# Rapid and robust pairwise genome alignment with high sensitivity

**DOI:** 10.64898/2026.12.12.773488

**Authors:** Alejandro Gonzales-Irribarren, Nil T. Mu, Bogdan M. Kirilenko, Peter F. Stadler, Michael Hiller

## Abstract

Pairwise whole-genome alignments are fundamental for comparative genomics, but generating sensitive, high-quality alignments at scale remains computationally demanding. Here, we present hspZ, a GPU engine for the seed-and-filter stage of LASTZ. Through several algorithmic improvements, including more efficient seed indexing and a two-stage ungapped extension procedure, hspZ increases GPU utilization and reduces computational overhead, identifying high-scoring segment pairs 50-times faster than KegAlign. We integrate hspZ into make_lastz_chains, a containerized Nextflow pipeline that automates high-quality pairwise genome alignment generation. The pipeline combines sensitive alignment parameters with methods that provide robustness to incompletely-masked repeats, improve alignment specificity, and recover additional repeat-overlapping alignments. We show that make_lastz_chains increases alignment coverage across 92 mammalian genomes, with median gains of 1.58% in exons and 3.17% genome-wide, and enables alignments of diverse eukaryotes, including genomes as large as 82 Gb. Finally, we demonstrate its scalability by generating 7,661 pairwise alignments against eight vertebrate T2T references.

The pipeline is available at https://github.com/hillerlab/make_lastz_chains, and the alignments are available at https://genome.senckenberg.de/download/T2TAlignmentChains/.

## Introduction

As high-quality genome assemblies accumulate across the tree of life (Blaxter et al., 2025; Darwin Tree of Life Project Consortium, 2022; Formenti et al., 2026), the bottleneck in comparative genomics is shifting from producing genomes to genome-wide comparisons. Analyses once restricted to a handful of taxa now often span hundreds of assemblies (Christmas et al., 2023; Morales et al., 2025, 2026; Stiller et al., 2024). Genome alignments are central to comparative genomics, enabling comparisons of genomic sequences across species. They reveal conserved sequences and genomic rearrangements, support the inference of gene and exon gains and losses, enable comparative gene annotation and orthology inference (Blumer et al., 2022; Christmas et al., 2023; Damas et al., 2022; Huelsmann et al., 2019; Malovichko et al., 2026; Osipova et al., 2026). Because multiple genome alignments are commonly constructed from pairwise genome alignments (Armstrong et al., 2020; Blanchette et al., 2004), generating pairwise genome alignments that combine high sensitivity with the scalability needed to keep pace with the rapid growth of genome collections has become a key challenge.

Pairwise whole-genome alignments are commonly represented as alignment chains, which consist of collinear local alignments that occur in the same order and orientation in both genomes (Kent et al., 2003). Constructing chains requires identifying local alignments in an all-vs-all comparison of the two genomes, typically using an alignment strategy that first identifies seed hits, which are then extended without gaps and filtered based on score thresholds to generate high-scoring segment pairs (HSPs) (Altschul et al., 1990; Harris, 2007; Schwartz et al., 2003). HSPs are then extended into gapped local alignments, which are subsequently organized into chains. At genome scale, HSP generation requires evaluating an enormous number of candidate matches, making this seed-and-filter step computationally demanding but inherently parallelizable. High sensitivity at this stage is critical for detecting alignments between diverged homologous regions (Sharma & Hiller, 2017), because missing such alignments limits downstream analyses. However, more sensitive alignment parameters also increase the number of candidate matches that must be evaluated, further increasing computational costs.

LASTZ is a widely used local alignment tool for genome comparisons (Harris, 2007) and has a particularly high alignment sensitivity (Gulhan et al., 2025). The seed-and-filter step is the computational bottleneck of LASTZ, accounting for ~98% of its runtime (Goenka et al., 2020), but is also inherently parallelizable. SegAlign (Goenka et al., 2020) and its faster and more efficient successor, KegAlign (Gulhan et al., 2025), exploit this parallelism by performing the seed–filter–extend step on a GPU, followed by LASTZ for gapped alignment. Although KegAlign substantially reduces runtime, it has limitations in GPU utilization and cannot process genomes exceeding 6.4 Gb.

Here, we present hspZ, a new GPU engine for the seed-and-filter step, and integrate it into a substantially redesigned make_lastz_chains pipeline for rapid and sensitive pairwise genome alignment. We benchmark runtime and alignment coverage, demonstrate robustness to unmasked repeats and applicability to genomes of extreme size, and show scalability by generating 7,661 new vertebrate genome alignments.

## Results

### hspZ is a new GPU engine for the seed-and-filter stage of LASTZ

hspZ uses the same seeds, scoring schemes, and thresholds as KegAlign (Gulhan et al., 2025), but incorporates several algorithmic and implementation improvements that increase GPU utilization and reduce computational overhead (Fig. 1A). These include more balanced partitioning of reference sequences, deterministic and lock-free reference seed index construction, GPU-based query seed generation when multiple GPUs are used, more efficient GPU thread utilization, and improved data transfer and memory access. hspZ further reduces seed lookup overhead by combining seed variants into a single reference index lookup when sufficient GPU memory is available. Importantly, hspZ implements a two-stage procedure to accelerate the computationally expensive ungapped extension step. hspZ first performs a lightweight ungapped extension to filter seed hits, applying the full extension only to the <1% of hits that pass this initial filter. For multi-GPU runs, workload-aware scheduling improves load balancing, particularly when chromosome sizes vary substantially. In addition, hspZ supports pre-building and reusing the reference seed index, avoiding repeated index construction when aligning multiple query genomes against the same reference.

**Figure 1:**
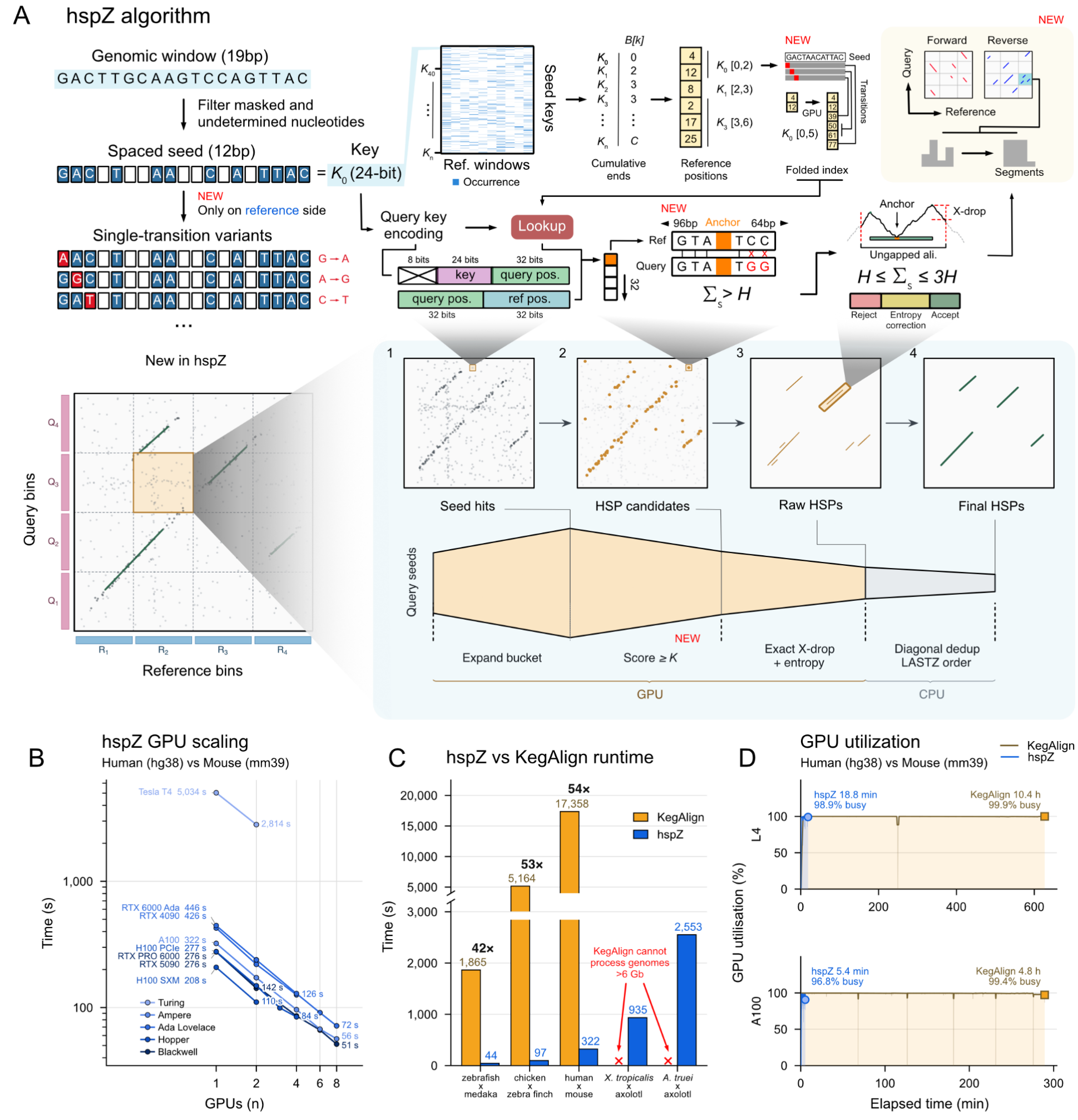
Overview of the hspZ algorithm and the make_lastz_chains pipeline. (A) Illustration of the hspZ workflow. hspZ uses a similar seed-and-filter strategy as KegAlign, but differs in key aspects, indicated by ‘New’ in red font. (B) hspZ runtimes scale linearly with the number of GPUs, tested across 8 different GPUs (C) hspZ is 50-times faster than KegAlign in different vertebrate pairs producing the same output. (D) hspZ and KegAlign achieve 96.8% and 99.4% GPU utilization during a human-mouse run, respectively.

To evaluate the performance and scalability of hspZ, we benchmarked 21 pairs of vertebrate genomes spanning mammals, birds, reptiles, amphibians and fish. hspZ completed each alignment on a single A100 GPU in 44 s to 43 min (Supplementary Table 1). We evaluated hspZ on 14 different GPU models spanning five NVIDIA architectures from Turing to Blackwell. hspZ achieved near-linear speedups with increasing GPU count, from two to eight GPUs (Fig. 1B, Supplementary Table 2).

We next compared hspZ with KegAlign on three representative vertebrate genome pairs: human-mouse, chicken-zebra finch, and zebrafish-medaka. On a single A100 GPU, hspZ was 42-54 times faster than KegAlign (Fig. 1C, Supplementary Table 3). Under matched genome partitioning, both tools produced identical sets of distinct HSPs and achieved similar GPU utilization (Fig. 1C,D; Supplementary Figure 2). With multiple GPUs, hspZ remained 39-50 times faster than KegAlign (Supplementary Table 3).

**Figure 2:**
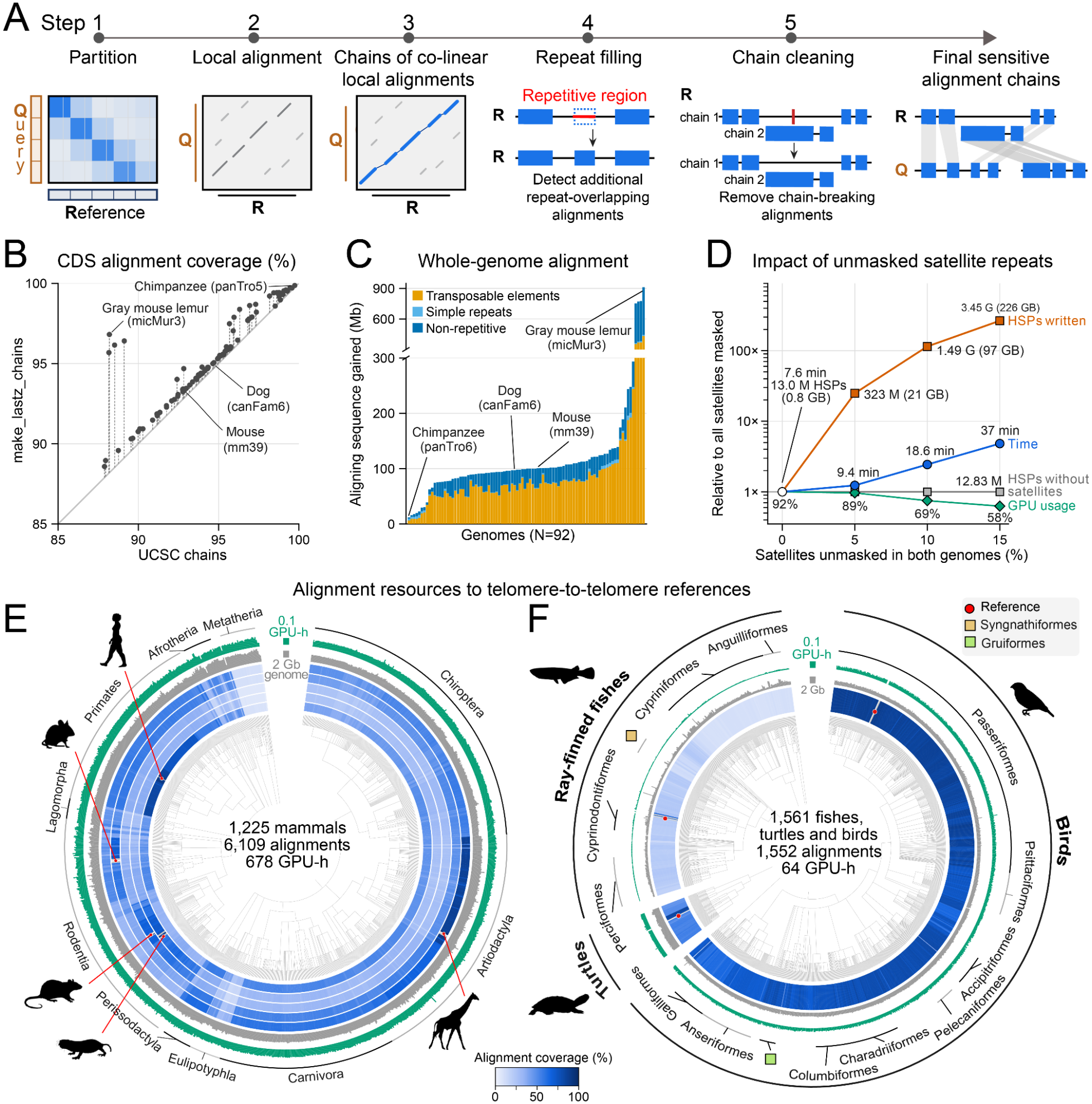
Improved alignment coverage, repeat robustness, and scalability with make_lastz_chains. (A) Illustration of major steps in the make_lastz_chains pipeline, integrating tools to detect additional repeat-overlapping alignments and improve alignment specificity. (B) Comparison of CDS alignment coverage shows that make_lastz_chains consistently achieved a higher coverage than UCSC chains across alignments between human and 92 placental mammal assemblies. (C) Increase in whole-genome alignment coverage (Mb) achieved by make_lastz_chains compared with UCSC chains across 92 placental mammal assemblies, with newly aligned sequence subdivided into transposons, simple repeats, and non-repetitive sequence. (D) Impact of repeat masking in hspZ runtimes, GPU usage, number of HSPs and output. (E, F) New whole-genome alignment resources against multiple T2T reference genomes for 1,225 mammals (E) and 1,025 birds, 69 turtles, and 458 fish species (F). Alignment coverage is indicated by a blue color gradient. GPU hours for hspZ and genome sizes are shown as green and grey bar charts, respectively.

### make_lastz_chains pipeline produces sensitive pairwise genome alignments

We integrated hspZ into make_lastz_chains, a new containerized Nextflow pipeline for generating sensitive pairwise genome alignments and refining the resulting chains (Fig. 2A). In addition to hspZ, the pipeline supports KegAlign and CPU-based LASTZ as alignment backends, allowing it to be used in both GPU and non-GPU environments. By default, make_lastz_chains uses highly sensitive local alignment parameters selected to recover additional alignments between orthologous exons, particularly across larger evolutionary distances (Sharma & Hiller, 2017), together with more permissive chaining parameters. Importantly, the pipeline automatically improves the resulting chains using faster Rust-based reimplementations of two dedicated tools. RepeatFiller now uses hspZ and LASTZ to detect additional repeat-overlapping alignments missed during the initial local alignment step and incorporates them into the chains (Osipova et al., 2019), and chainCleaner improves alignment specificity by removing local alignments that obscure the evolutionary history of genomic rearrangements (Suarez et al., 2017). Across the 21 vertebrate pairs, the pipeline required a median of 0.068 GPU hours (range 0.01-1.09) and 56.8 CPU hours per alignment (Supplementary Table 1), with LASTZ gapped extension accounting for 95% of the total CPU time.

### Sensitivity comparison with UCSC chains

To evaluate alignment sensitivity, we compared make_lastz_chains alignments with the corresponding UCSC Genome Browser chains (Casper et al. 2026), which often use less sensitive alignment parameters selected according to the evolutionary distance to the reference species (*UCSC Hg38 100-Way Parameters*, n.d.).

We assessed the fraction of human CDS and exonic sequence (including UTRs) covered by alignments to 92 mammalian genomes. make_lastz_chains consistently aligned a larger fraction of human exonic and CDS sequence than UCSC across all 92 assemblies, with a median increase of 1.58% (0.09%-24.9%) for exons and 0.53% (0.06%-8.6%) for CDS (Fig. 2B, Supplementary Table 4). For example, for mouse, exonic coverage increased from 66.3% to 68% and CDS coverage from 92.8% to 93.3% with make_lastz_chains. Whole-genome alignment coverage also increased consistently across the 92 assemblies, with a median increase of 3.2% (0.24%–30.8%), which corresponds to a median of 93 Mb of additional aligned sequence (Fig. 2C). Most of this newly aligned sequence overlaps transposons.

### Robustness to incomplete repeat masking

Incomplete repeat masking can cause excessive alignment runtimes and memory consumption when non-orthologous repeat copies generate massive numbers of HSPs, often causing existing pipelines to crash. To address this, make_lastz_chains includes a two-step procedure that detects regions with exceptionally high HSP densities in both reference and query genomes. HSPs originating within these regions can be discarded before gapped extensions, and the corresponding genomic regions are soft-masked for subsequent chaining and chain refinement. We benchmarked this approach by aligning human and chimpanzee after deliberately unmasking different fractions of satellite repeats (5%, 10%, and 15%). Whereas KegAlign+LASTZ required 7.52 h of GPU time and 6,410 h of CPU time at 15%, hspZ+LASTZ within make_lastz_chains completed the alignment using only 0.01 h of GPU time and 24 h of CPU time (Fig. 2D; Supplementary Table 5).

### Alignment of large and diverse genomes

While mammalian genomes typically span ~3 Gb, other eukaryotes have substantially larger genomes, making pairwise alignment computationally challenging or even infeasible with existing approaches. To evaluate the applicability of make_lastz_chains to such genomes, we aligned the coastal tailed frog (3.7 Gb genome) against axolotl (29.1 Gb genome), two pine tree species (Southern Chinese pine with 24.4 Gb vs. Whitebark pine with 27.6 Gb), and wheat (14.6 Gb) against oat (11.1 Gb). Whereas KegAlign could not process these genome pairs because the assemblies exceeded its memory-buffer capacity, make_lastz_chains using hspZ completed the alignments in 0.71–1.66 GPU hours and 170.33–13,836.11 CPU hours (Supplementary Table 6). Even aligning two lungfish species with extreme genome sizes (82.3 and 39.6 Gb) succeeds in 32.6 GPU hours and LASTZ 92,092 CPU hours. These results demonstrate that make_lastz_chains can generate pairwise alignments within reasonable runtimes across a range of large and diverse eukaryotic genomes.

### Thousands of pairwise alignments against vertebrate T2T references

To demonstrate the scalability of GPU-based alignment with hspZ, we used a compute node equipped with eight A100 GPUs and executed make_lastz_chains to generate pairwise whole-genome alignments of 1,225 mammal genomes against the human (T2T-CHM13v2.0), mouse, rat, naked mole rat and Masai giraffe T2T genomes (Kim et al., 2026; K. Li et al., 2026; Q. Li et al., 2026; Nurk et al., 2022; Sokolowski et al., 2026). We also aligned 1,025 bird genomes against the zebra finch T2T genome (Formenti et al., 2025), 69 turtle genomes against the Chinese softshell turtle T2T genome (Z. Li et al., 2026), and 458 fish genomes against the medaka T2T genome (Suzuki et al., 2026) (Fig. 2E, F; Supplementary Tables 7-10).

Across the 7,661 genome alignments, the pipeline required a median of 0.142 GPU hours and 23.2 CPU hours per alignment for mammals, 0.066 GPU hours and 9.7 CPU hours for birds, 0.095 GPU hours and 39.1 CPU hours for turtles, and 0.030 GPU hours and 8.3 CPU hours for fish (Fig. 2F, Supplementary Fig. 4). Based on the on-demand price of $1.19 per A100 GPU-hour on RunPod, the median GPU step for a mammal, bird, turtle, and fish alignment would cost $0.13, $0.06, $0.08, and $0.02, respectively. Across all 7,661 alignments, we estimate a total cost of just $883 for the GPU step. At the ~50-fold longer runtime, the equivalent KegAlign GPU cost would be ~$44,000.

All alignments are available at https://genome.senckenberg.de/download/T2TAlignmentChains/. These resources demonstrate the scalability of make_lastz_chains and enable the rapid generation of sensitive pairwise alignments across vertebrates, providing a foundation for comparative vertebrate genomics.

## Discussion

We present hspZ, a GPU-based engine for the seed-and-filter stage of LASTZ that substantially increases computational efficiency, enabling rapid genome alignments without compromising alignment sensitivity. We integrated hspZ into make_lastz_chains, an automated, containerized Nextflow pipeline. By combining GPU acceleration with sensitive alignment parameters and improvement approaches that recover additional repeat-overlapping alignments, make_lastz_chains enables the generation of highly sensitive pairwise genome alignments at scale. Although masking repeats in the reference and query genomes remains essential, the pipeline is robust to residual unmasked satellite and other repeats that can otherwise overwhelm downstream alignment steps. Aligning exceptionally large genomes, such as those of certain plants and amphibians, has been particularly challenging; make_lastz_chains now enables their sensitive alignment within reasonable runtimes. Finally, we demonstrate the scalability of our approach by generating 7,661 pairwise alignments against eight vertebrate T2T references, providing valuable resources for comparative genomics.

## Methods

### hspZ: a new GPU backend for the seed-and-filter stage

hspZ is written in Rust and compiled for NVIDIA GPUs with the cuda-oxide compiler (https://github.com/NVIDIA/cuda-rust), available at github.com/hillerlab/hspZ. A single binary, built for compute capability 7.5 (forward-compatible with newer architectures) and 8.0, was tested on NVIDIA GPUs of the Turing (T4), Ampere (A100, A40), Ada Lovelace (L4, RTX 4090, RTX 6000 Ada, RTX 2000 Ada), Hopper (H100), and Blackwell (B200, RTX 5090, RTX PRO 6000/4500/4000 Blackwell) generations. The same code runs on AMD GPUs through ZLUDA (https://github.com/vosen/ZLUDA), a layer that runs CUDA programs on AMD hardware. hspZ reads FASTA, compressed FASTA and 2bit files and writes HSPs in the segment format of KegAlign, which LASTZ can read with its --segments option.

hspZ reproduces the core seeding and filtering strategy of KegAlign (Gulhan et al., 2025), using 12-of-19 spaced seeds (pattern 1110100110010101111, default seed as in LASTZ) that allow one transition, a reference index storing the positions of each seed, and ungapped X-drop extension step (default X-drop threshold 910) using the HOXD70 substitution matrix (Chiaromonte et al., 2002; Harris, 2007). HSPs are retained if their scores meet or exceed the default threshold of 3,000. An entropy correction reduces the scores of low-complexity HSPs. HSPs with fewer than 20 matching, unambiguous bases are evaluated using their uncorrected scores, whereas HSPs scoring above three times the threshold bypass entropy correction. Duplicate HSPs and HSPs contained within another HSP on the same diagonal are removed, and the remaining HSPs are sorted in the order expected by LASTZ. By default, HSPs are detected on both DNA strands. The scoring matrix, X-drop threshold, and minimum HSP score can be adjusted by the user. Instead of the default 12-of-19 seed, users can alternatively select a 14-of-22 seed pattern.

hspZ incorporates several algorithmic and implementation optimizations that together substantially improve the speed of the seed-and-filter stage compared with KegAlign.

1. hspZ uses the Longest Processing Time First (LPT) algorithm to construct more balanced reference and query bins, replacing the input-order-dependent sequential bin filling used by KegAlign’s core implementation.
2. hspZ builds the reference seed index using a deterministic parallel strategy. Threads independently count seed occurrences over disjoint reference regions, and prefix sums assign non-overlapping write ranges. The implementation also provides a cache-partitioned builder that groups seed keys into smaller partitions and uses stable counting sorts to improve memory locality. This avoids per-position atomic operations and preserves ascending genomic order within each seed bucket, regardless of thread count. In contrast, KegAlign uses atomic increments to assign positions within buckets, resulting in an ordering that depends on thread scheduling.
3. hspZ handles query seed generation differently depending on the number of GPUs. When running on multiple GPUs, query seeds are generated directly on the GPU, eliminating the need to transfer seed lists from the CPU. When using a single GPU, query seeds are generated on the CPU, but the CPU prepares the next batch of seeds and transfers them asynchronously to the GPU, reducing the time spent waiting for data transfers.
4. hspZ minimizes GPU-to-CPU data transfer by keeping intermediate computations on the GPU. Similar to KegAlign, which uses Thrust-based prefix sums, hspZ computes running totals (prefix sums) directly on the GPU, but uses a custom blockwise implementation that transfers only small per-block summaries to the CPU to calculate cumulative offsets. This approach is used both for counting seed hits to determine batch boundaries and for identifying HSPs passing the score threshold for compaction.
5. To reduce seed lookup overhead, hspZ can construct an additional “transition folded” reference index that combines the positions associated with each seed and its permitted single-transition variants. For the default 12-of-19 spaced seed, allowing one transition at any one of the 12 positions gives 13 seed variants: the original seed and 12 single-transition variants. The transition folded index reduces the number of reference index lookups from 13 to one per query position while preserving the same seed hits. Because the folded index requires additional GPU memory, this optimization is enabled only when sufficient memory is available; otherwise, hspZ uses the original seed lookup strategy.
6. By binning seed hits into reference-coordinate windows before ungapped extension, hspZ improves GPU cache utilization when accessing reference bases. Seed hits can also be written directly into their corresponding windows during hit expansion, avoiding a separate sorting step.
7. hspZ uses a two-stage ungapped extension procedure. First, it applies a computationally inexpensive score filter to reject seed hits that cannot reach the HSP score threshold. Hits that cannot be rejected by this filter undergo exact score-only ungapped X-drop extension, without entropy correction or coordinate tracking, producing a pass/reject bit for each seed hit. Full ungapped extension, including coordinate recovery and entropy correction where applicable, is then performed only on the compacted, small fraction of seed hits passing the score filter. For example, when aligning human chromosome 20 against a 4 Mb region of mouse chromosome 19, only 27,342 of 162 million seed hits (0.017%) passed the score threshold. Hence, this improvement substantially reduces the amount of computation required.
8. Instead of assigning 128 threads per seed as in KegAlign, hspZ processes groups of 32 consecutive seeds using a single GPU warp (32 threads), distributing their seed hits across the available threads. This strategy substantially reduces the number of idle threads, particularly for sparse seeds, while improving memory access efficiency during seed-hit expansion. When transition folding is enabled, the grouped kernel instead processes four seeds per warp.
9. When running on multiple GPUs, hspZ estimates the computational cost of each reference bin based on its size and the total query length. Reference bins, together with all their query-bin comparisons, are then distributed across GPUs using the LPT algorithm to balance the estimated workload. This reduces GPU idle time, particularly when chromosome sizes are highly uneven.

In addition to these optimizations, hspZ fixes a bug in KegAlign in which uninitialized reference and query base variables during GPU-based ungapped extension can lead to incorrect entropy calculations.

For the common use case of aligning one reference against many queries, hspZ also supports pre-building and storing the reference seed index (k-mer lookup tables and encoded reference sequence) as binary files on disk using the --query-list parameter. Subsequent alignments can load this index directly, avoiding repeated seed index construction and thus reducing runtime.

### Multi-GPU configuration of hspZ

The number of GPUs that hspZ can effectively use depends on how the reference and query genomes are partitioned into work units. hspZ groups whole chromosomes or scaffolds into bins targeting 500 Mb by default, without splitting individual sequences. Under whole-bin scheduling, each reference bin is assigned to a single GPU, which builds and reuses its seed index across all query bins. Thus, a reference of *N* blocks cannot use more than *N* GPUs. For example, the human genome (3.1 Gb) is divided into seven blocks and can use up to seven GPUs, whereas bird and fish genomes of 1-1.5 Gb are divided into two or three blocks and can use only that number of GPUs.

To overcome this limitation, hspZ also supports work-unit scheduling, in which multiple GPUs process different query bins against the same reference bin, each maintaining its own copy of the seed index. This is particularly useful when aligning a small reference against a much larger query, such as Xenopus tropicalis (1.4 Gb, three reference bins) against the 29 Gb axolotl genome. Work-unit scheduling is enabled automatically when multiple compatible GPUs are available, allowing hspZ to use more GPUs than reference bins, although additional index copies increase memory use and may limit scaling efficiency. We therefore recommend selecting the number of GPUs based on both the number of reference and query bins and the available GPU memory. When processing multiple query genomes against the same reference, hspZ can also distribute their work units across the available GPUs.

### hspZ runtime benchmarks

To benchmark hspZ runtime, we aligned 21 pairs of vertebrate genomes spanning mammals, birds, reptiles, amphibians, and fish (Supplementary Table 1). For each assembly, we retained all sequences except unplaced, random, alternative, fix, and haplotype sequences, as well as the mitochondrial genome. Genomes were provided as 2bit files, except for the axolotl assembly, whose 2bit file uses a 64-bit format that hspZ cannot read; we therefore used FASTA format instead.

All runs were performed on a single NVIDIA A100 GPU (80 GB) and 24 CPUs using CUDA 13.2. We executed hspZ from its release container using Apptainer 1.5.3 and the command ‘hspZ run -r target.2bit -q query.2bit -o out --gpus 1 -t 24 --time’. Runtime was defined as the wall clock time of the entire container process, from the start of genome reading to the writing of the final HSP output.

To examine how GPU architecture affects hspZ runtime, we aligned the human and mouse genomes using 14 GPU models representing five NVIDIA architectures, from Turing to Blackwell. The models were Turing (T4), Ampere (A100, A40), Ada Lovelace (L4, RTX 2000 Ada, RTX 4090, RTX 6000 Ada), Hopper (H100 PCIe, H100 SXM), and Blackwell (RTX PRO 4000, RTX PRO 4500, RTX 5090, RTX PRO 6000, B200), with memory capacities ranging from 16 to 180 GB. Except for the A100 and L4 in our cluster and a T4 available through Kaggle, all GPUs were rented on demand from two cloud providers (RunPod and Spheron). On each machine, hspZ was allocated all available CPU threads: 4 for the T4, 8 for the L4, 24 for the A100 (as in the earlier experiments), and between 32 and 256 on the rented machines. Genomes were supplied as FASTA files; their checksums were verified on each host. We then aligned the complete genomes using default settings (without --time) and calculated the mean runtime.

Additionally, to measure multi-GPU scaling, we aligned the human (hg38) and mouse (mm39) genomes using multiple GPUs within the same machine (--gpus *N*). We used two to eight A100 GPUs on our cluster node and two T4 GPUs on Kaggle. On rented machines, we used up to eight RTX PRO 6000 or RTX 6000 Ada GPUs, up to four H100 PCIe or RTX 4090 GPUs, and two H100 SXM or RTX 5090 GPUs. As in the single-GPU experiments, hspZ was allocated all available CPU threads. Each multi-GPU series included a single-GPU measurement on the same machine, and speedups were calculated relative to this measurement. For the A100, we used the 24-CPU single-GPU run described above as the reference.

### hspZ vs. KegAlign benchmarks

To compare runtimes, we ran hspZ (0.1.3) and KegAlign (0.3.4) on three vertebrate pairs: human-mouse (GCF_000001405.38, GCF_000001635.27), chicken-zebra finch (GCF_000002315.5, GCF_000151805.1), and zebrafish-medaka (GCF_000002035.6, GCF_000313675.1). We used identical default chromosome partitioning (hspZ --kegalign-bins) and identical parameters: block size of 500 Mb, 12-of-19 spaced seeds with one transition allowed, a step size of 1, the HOXD70 substitution matrix, an X-drop threshold of 910, an HSP score threshold of 3,000 after entropy correction, and HSP detection on both strands. To measure GPU runtime only, we ran KegAlign with --nogapped, so that both tools stopped after writing the HSPs.

All runs were run twice under the same configuration on the same NVIDIA A100 GPU node with 24 CPUs, and runtimes were averaged to get robust results. For hspZ, we provided the genomes in 2bit format. Because KegAlign accepts only FASTA, all 2bit genome files were converted to that format, preserving soft-masked nucleotides. We ran ‘kegalign target.fa query.fa ./ --nogapped --num_gpu 1 --num_threads 24 --debug’ in its output directory. We ran ‘hspZ run -r target.2bit -q query.2bit -o out --gpus 1 -t 24 --time’. GPU utilization was measured with nvidia-smi. For human-mouse, we additionally used a server node with a single NVIDIA L4 GPU (24 GB) with 8 CPU cores.

Additionally, we measured the multi-GPU scaling of hspZ and KegAlign by running the human-mouse pair on 2, 4, 6 and 8 NVIDIA A100 GPUs, specifying the number of GPUs with --gpus *N* and the default thread count (48 CPUs). Speed-ups are reported relative to the single-GPU baseline.

### Comparison of HSP identification between hspZ and KegAlign

To assess whether hspZ and KegAlign identify the same HSPs, we compared their output using the human and mouse genomes. We sorted all HSP output lines using LC_ALL=C and compared the outputs both with and without removing duplicate lines. We classified a distinct HSP reported by only one tool as a match if it contained, or was contained in, an HSP on the same diagonal in the other tool’s output. Because KegAlign removes identical HSPs within each 10 Mb query interval, we also compared the outputs file by file for runs using KegAlign’s bin layout. We removed identical HSPs from each hspZ output file in the same way, retaining only the first occurrence. We then matched files by name, accounting for the different naming conventions: KegAlign names files by the start coordinate of the reference block, whereas hspZ uses the block index.

When hspZ used KegAlign’s bins, both tools reported the same 15,915,483 HSPs in byte-identical output. When hspZ used its own bins, it reported the same 15,915,487 distinct HSPs as KegAlign, differing only in the number of duplicate copies. This small discrepancy arises from the different binning procedures. Both tools remove duplicate HSPs and HSPs contained within a larger HSP within each batch of seed matches, but not across batches. Consequently, a small number of duplicate or redundant HSPs may remain in the output if seed hits from the same genomic region are assigned to different batches. Because hspZ uses Longest Processing Time-balanced bins rather than KegAlign’s sequential bins, the two tools may partition seed hits differently, resulting in slightly different HSP sets, despite using the same seeding and extension parameters. These differences do not affect downstream results in practice, as LASTZ handles redundant HSPs during gapped extension. Consistent with this, we confirmed that the resulting gapped alignments are virtually identical between hspZ and KegAlign. If a direct comparison of HSP outputs is desired, the --kegalign-bins option instructs hspZ to reproduce KegAlign’s bin layout, ensuring identical deduplication scopes and HSP outputs.

### make_lastz_chains pipeline

make_lastz_chains (v4.0.0; https://github.com/hillerlab/make_lastz_chains) automates the rapid generation of sensitive pairwise genome alignment chains. Conceptually, the workflow follows the UCSC pipeline script doBlastzChainNet.pl (https://genomewiki.ucsc.edu/index.php/DoBlastzChainNet.pl), but replaces several components with updated tools and incorporates additional steps. The pipeline is implemented in Nextflow (Di Tommaso et al., 2017) and distributed as a containerized workflow (Docker/Apptainer) to ensure reproducibility across computing environments (Kurtzer et al., 2017). It accepts soft-masked genome sequences in plain or compressed FASTA or 2bit format and outputs a gzip-compressed chain file and its correspondent statistics.

The pipeline is highly modular and supports three alignment backends that can be specified in the input parameter file: (i) LASTZ (default), (ii) KegAlign, and (iii) hspZ. Before alignment, the reference and query genomes are checked for formatting and consistency, and their chromosome sizes are determined. With the LASTZ backend, the reference and query genomes are partitioned into chunks (default sizes: 175 Mb and 50 Mb, respectively, with a 10-kbp overlap between consecutive query chunks), and each reference–query chunk pair is aligned independently on the CPU. With hspZ, chromosomes are grouped into reference and query bins (default reference size: 500 Mb), and all reference–query bin pairs are processed on GPUs. KegAlign performs its own internal genome partitioning, with an optional chromosome-binning strategy to enable concurrent GPU processing. Both GPU backends perform seed matching and ungapped extension to identify HSPs, which are subsequently passed to LASTZ for gapped extension on CPUs.

To mitigate the effects of incomplete repeat masking, the pipeline implements a two-stage procedure to detect genomic regions with exceptionally high HSP densities. First, HSPs are counted in 100 kb x 100 kb blocks of the pairwise alignment space, separately for each chromosome pair and strand. If a block contains at least 100,000 HSPs, dense regions are identified using HSP counts in 10-kb windows along each genome, aggregated independently across all partner chromosomes and both strands. Windows containing at least 100,000 HSPs initiate dense regions, which are extended through adjacent windows containing at least 10,000 HSPs. Regions separated by at most 10 kb are merged. By default, make_lastz_chains reports these regions. When filtering is enabled (--dense_windows filter), HSPs starting within these regions in either genome are discarded before gapped extension, and these regions are soft-masked for subsequent chaining and chain refinement.

All three backends use sensitive alignment parameters that provide sufficient sensitivity to align orthologous exons between placental mammals (K=2400, L=3000, Y=9400, H=2000, HOXD70 scoring matrix) (Sharma & Hiller, 2017). The resulting local alignments are temporarily stored in PSL format.

Local alignments are then converted into chains using axtChain (Kent et al., 2003) with default parameters, except for linearGap=loose. PSL processing, including splitting by reference chromosome and bundling, is performed using psltools (https://github.com/alejandrogzi/psltools), a Rust reimplementation of the UCSC axtToPsl and pslSortAcc tools. Chain file operations, including sorting, merging, filtering, and scoring, are performed using chaintools (https://github.com/alejandrogzi/chaintools), a Rust reimplementation of the UCSC chainSort, chainMerge, chainFilter, and chainScore tools (Kent et al. 2003). The resulting per-chunk chain files are merged into a single chain file.

To recover additional repeat-overlapping alignments missed during the initial alignment, the pipeline runs RepeatFiller (Osipova et al., 2019). RepeatFiller identifies unaligned regions flanked by co-linear aligned blocks, removes soft-masking from these regions, and performs an additional local alignment step using LASTZ (default) or hspZ for GPU-accelerated seed matching and ungapped extension, followed by LASTZ gapped extension, with parameters K=2000 and L=3000. Only gaps between 30 and 20,000 bp in both the reference and query, within chains scoring at least 1,000, are considered. Newly detected co-linear local alignments are incorporated into the corresponding chains if their resulting mini-chains score at least 5,000. The LASTZ-based implementation is divided into up to 1,000 parallel jobs, whereas the hspZ-based implementation processes gaps in 100 partitions by default.

To improve alignment specificity, the pipeline uses a Rust reimplementation of chainCleaner (https://github.com/hillerlab/chainc) (Suarez et al., 2017) with parameters minBrokenChainScore=75,000 and -doPairs to remove chain-breaking local alignments. Chains scoring below 1,000 are removed in a final filtering step.

The pipeline outputs a log file containing execution times and memory usage, as well as alignment coverage statistics between the reference and query genomes.

### Alignment benchmark under incomplete repeat masking

To assess the robustness of hspZ to incomplete repeat masking, we aligned the human (hg38) and chimpanzee (GCA_028858775.2) genome assemblies after deliberately unmasking satellite repeats at four different levels (5%, 10%, and 15%). For each unmasking level, we quantified HSP density and the computational requirements of hspZ-based ungapped extension and subsequent LASTZ gapped extension within make_lastz_chains. To assess whether KegAlign can also handle unmasked repeats, we additionally performed an alignment with KegAlign+LASTZ at the 5%, 10% and 15% unmasking levels (Supplementary Table 5).

### Alignment coverage comparison of make_lastz_chains and UCSC chains

We compared alignment coverage of chains generated by make_lastz_chains (default settings, --aligner lastz) and UCSC, using human hg38 as the reference genome and 92 placental mammals as query species. UCSC alignment chains were downloaded from the UCSC download server (https://hgdownload.soe.ucsc.edu/goldenPath/hg38) (Casper et al. 2026). We measured alignment coverage using chaintools v0.0.13 (https://github.com/alejandrogzi/chaintools) with the commands ‘chaintools coverage --side reference --feature exon’ or ‘--feature cds’ or ‘chaintools stats’ for whole-genome coverage. This procedure counts a base as aligned if it overlaps an ungapped local alignment block in a chain.

We first calculated exonic and CDS alignment coverage as the fraction of human exonic or coding sequence covered by alignments, using protein-coding genes from the comprehensive GENCODE v50 annotation of chromosomes 1–22, X, Y and M (Mudge et al., 2025). Exonic sequence was defined as the union of all exons of all transcripts of these genes (totalling 137.7 Mb), and CDS sequence as the union of their annotated coding regions, including stop codons (38.55 Mb).

To compare alignment coverage across the whole genome, we quantified the fraction of the human genome covered by at least one chain alignment block. We restricted both chain sets to chromosomes 1–22, X, Y and M, together with unlocalized and unplaced scaffolds, and excluded chains on alternative haplotypes and fix patches. Alignment coverage was defined as the fraction of the 2,948.6 Mb of non-N bases in the reference assembly overlapping at least one aligned block, measured on the human side using chaintools coverage (v0.0.13). To characterize the sequence contributing to differences in alignment coverage, we divided these bases into four non-overlapping classes based on the hg38 RepeatMasker annotation from the UCSC Genome Browser (Casper et al. 2026): transposable elements (LINE, SINE, LTR, DNA, RC and Retroposon classes; 1,412.8 Mb), simple and tandem repeats (Simple_repeat, Low_complexity and Satellite; 121.4 Mb), other repeats (small RNA-derived and unknown repeats; 1.9 Mb), and non-repetitive sequence (1,412.5 Mb). Bases overlapping multiple classes were assigned to the first matching class in the given precedence order. Bases covered by make_lastz_chains but not by the UCSC chains were classified as gained, whereas bases covered by the UCSC chains but not by make_lastz_chains were classified as lost. The net difference was calculated as the number of gained bases minus the number of lost bases.

### CPU time profiling of make_lastz_chains

To profile the CPU time required by downstream steps after seed-and-filter, we benchmarked the alignment of human (hg38) and mouse (mm39) using make_lastz_chains in three configurations. Each configuration was run once on the same Slurm cluster using Nextflow 25.10.4 and Apptainer containers. The first configuration used LASTZ 1.04.60 for CPU-based alignment (--aligner lastz). The other two used KegAlign (--aligner kegalign) or hspZ (--aligner hspz) for seed-and-filter, followed by LASTZ for CPU-based gapped extension. All other parameters were left at their default values. All runs used the complete hg38 and mm39 assemblies in 2bit format.

For the KegAlign- and hspZ-based configurations, runtime measurements included the downstream processing steps, as well as input file conversion, HSP partitioning, and output writing. Both GPU-based configurations were run on the same node under identical conditions. CPU times were obtained from Nextflow execution traces and summed across all completed jobs; failed attempts were excluded.

### Alignments of large genomes

We used the following assemblies to test make_lastz_chains on large genomes: *Ambystoma mexicanum* (Axolotl; GCF_040938575.1), *Ascaphus truei* (Coastal tailed frog; GCF_040206685.1), *Triticum aestivum* (Bread wheat; GCF_018294505.1), *Avena sativa* (Oats; GCA_951802345.1), *Pinus tabuliformis* (Southern Chinese pine; GCF_031772625.1), *Pinus albicaulis* (Whitebark pine; GCA_034641835.3), *Lepidosiren paradoxa* (South American lungfish; GCA_040581445.1), and *Protopterus annectens* (West African lungfish; GCA_040939525.1). For wheat, the two pine trees, and the two lungfishes, we used the repeat softmasking provided by NCBI. For the other genomes, we generated a *de novo* repeat library assembly using RepeatModeler 2.0.5(Flynn et al., 2020) and then used the resulting library and RepeatMasker v.4.0.9 (parameters: -engine crossmatch -s) to soft-mask the genome. For the pine trees and lungfishes, we only included assembled chromosomes and excluded scaffolds, which slightly reduced assembly size from 27.6 to 24.08 Gb for *Pinus albicaulis*, from 87.2 to 82.3 Gb for *Lepidosiren*, and from 40.5 to 39.6 Gb for *Protopterus*.

KegAlign copies each input genome into a fixed 6 GiB buffer in main memory and terminates if the genome exceeds this capacity. Consequently, it cannot process genomes larger than approximately 6.4 Gb. For example, when using the 29.1 Gb axolotl assembly as the query, KegAlign stopped after 19 s with the error “Not enough memory in query DRAM”. In contrast, hspZ automatically partitions both genomes into bins and iteratively halves the bin size until each work unit fits within the available GPU, enabling alignments of genomes exceeding 6.4 Gb.

### Telomere-to-telomere alignment databases

We used the following T2T genomes as references: human GCA_009914755.4, mouse GCA_056825265.1, Norway rat GCF_021556685.1, Naked mole rat GCA_988278965.1, Masai giraffe GCF_054371585.1, Zebra finch GCF_048771995.1, Chinese soft-shelled turtle GCA_052426305.1, and Japanese medaka HLoryLati4 GCF_053564925.1 (Formenti et al., 2025; Kim et al., 2026; K. Li et al., 2026; Z. Li et al., 2026; Nurk et al., 2022; Sokolowski et al., 2026; Suzuki et al., 2026). Information about mammalian, bird, turtle and fish genomes used as queries is listed in Supplementary Tables 7-10. We used make_lastz_chains (4.0.0) with the hspZ (0.1.3) engine and default parameters for all alignments (K=2400) with the exception of closely related species to the reference where we used a higher HSP threshold (K=4500, L=4500).

## Acknowledgment

We thank Marco Thines for providing the GPU hardware and Christoph Sinai for technical support. This project has received funding from the German Research Foundation (HI1423/6-1) and the European Research Council (ERC) under the European Union’s Horizon 2020 research and innovation programme (grant agreement No. 101118919).

## Data and Code Availability

The make_lastz_chains pipeline and hspZ source code are available at https://github.com/hillerlab/make_lastz_chains and https://github.com/hillerlab/hspZ, respectively. All genome alignments are available at https://genome.senckenberg.de/download/T2TAlignmentChains/.

