## Supplementary Data for "Rapid and robust pairwise genome alignment with high sensitivity"

### Supplementary Information for
### Rapid and robust pairwise genome alignment with high sensitivity

The supplement contains

- Supplementary Figures 1 to 4

Supplementary Tables 1-10 are provided as sheets in an Excel file.

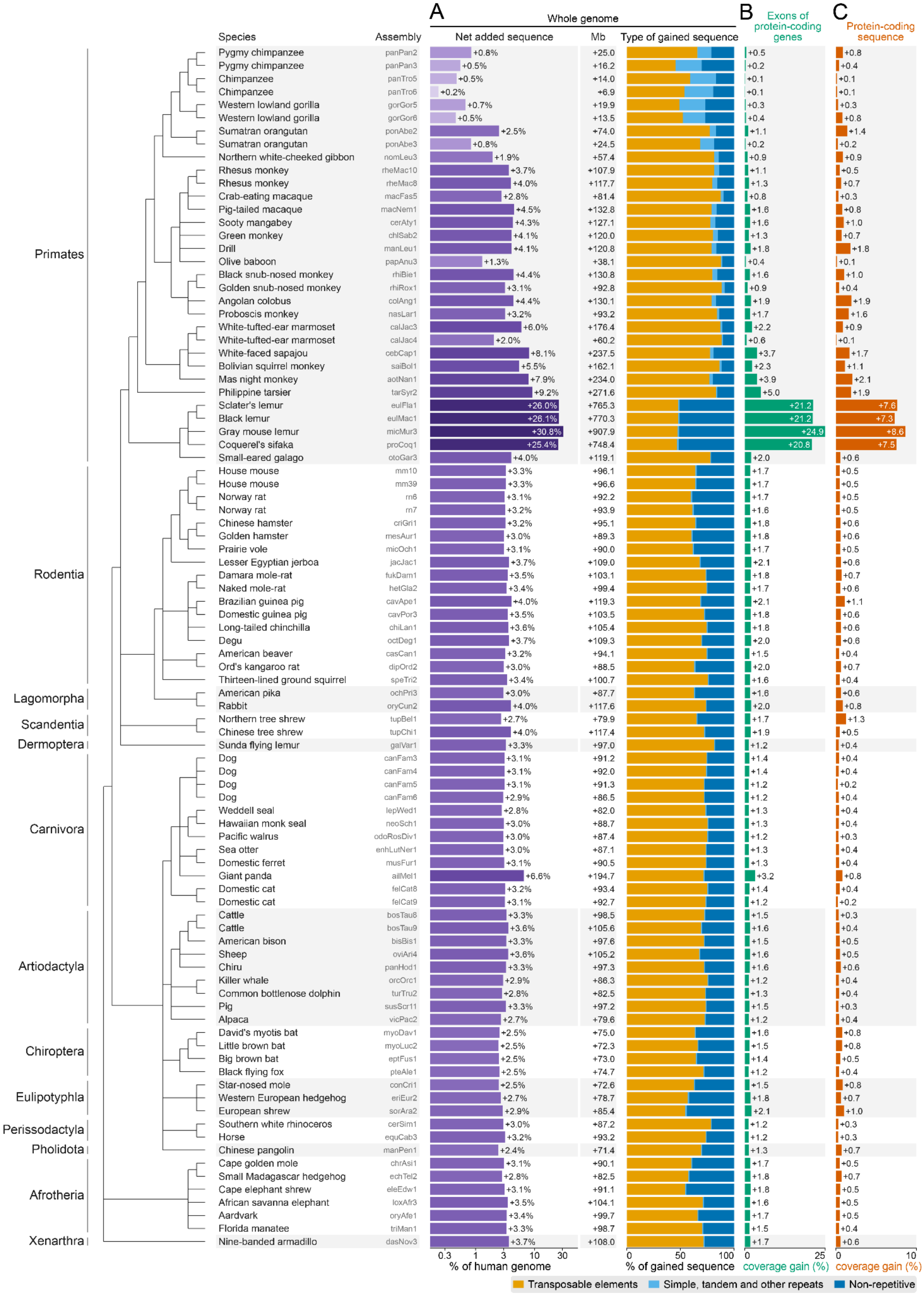

A
Whole genome
B
Exons of protein-coding genes
C
Protein-coding sequence
Species Assembly Net added sequence Mb Type of gained sequence
Primates
Pygmy chimpanzee panPan2 +0.8% +25.0 +0.5 +0.8
Pygmy chimpanzee panPan3 +0.5% +16.2 +0.2 +0.4
Chimpanzee panTro5 +0.5% +14.0 +0.1 +0.1
Chimpanzee panTro6 +0.2% +6.9 +0.1 +0.1
Western lowland gorilla gorGor5 +0.7% +19.9 +0.3 +0.3
Western lowland gorilla gorGor6 +0.5% +13.5 +0.4 +0.8
Sumatran orangutan ponAbe2 +2.5% +74.0 +1.1 +1.4
Sumatran orangutan ponAbe3 +0.8% +24.5 +0.2 +0.2
Northern white-cheeked gibbon nomLeu3 +1.9% +57.4 +0.9 +0.9
Rhesus monkey rheMac10 +3.7% +107.9 +1.1 +0.5
Rhesus monkey rheMac8 +4.0% +117.7 +1.3 +0.7
Crab-eating macaque macFas5 +2.8% +81.4 +0.8 +0.3
Pig-tailed macaque macNem1 +4.5% +132.8 +1.6 +0.8
Sooty mangabey cerAty1 +4.3% +127.1 +1.6 +1.0
Green monkey chlSab2 +4.1% +120.0 +1.3 +0.7
Drill manLeu1 +4.1% +120.8 +1.8 +1.8
Olive baboon papAnu3 +1.3% +38.1 +0.4 +0.1
Black snub-nosed monkey rhiBie1 +4.4% +130.8 +1.6 +1.0
Golden snub-nosed monkey rhiRox1 +3.1% +92.8 +0.9 +0.4
Angolan colobus colAng1 +4.4% +130.1 +1.9 +1.9
Proboscis monkey nasLar1 +3.2% +93.2 +1.7 +1.6
White-tufted-ear marmoset calJac3 +6.0% +176.4 +2.2 +0.9
White-tufted-ear marmoset calJac4 +2.0% +60.2 +0.6 +0.1
White-faced sapajou cebCap1 +8.1% +237.5 +3.7 +1.7
Bolivian squirrel monkey saiBol1 +5.5% +162.1 +2.3 +1.1
Mas night monkey aotNan1 +7.9% +234.0 +3.9 +2.1
Philippine tarsier tarSyr2 +9.2% +271.6 +5.0 +1.9
Sclater's lemur eulFla1 +26.0% +765.3 +21.2 +7.6
Black lemur eulMac1 +26.1% +770.3 +21.2 +7.3
Gray mouse lemur micMur3 +30.8% +907.9 +24.9 +8.6
Coquerel's sifaka proCoq1 +25.4% +748.4 +20.8 +7.5
Small-eared galago otoGar3 +4.0% +119.1 +2.0 +0.6
Rodentia
House mouse mm10 +3.3% +96.1 +1.7 +0.5
House mouse mm39 +3.3% +96.6 +1.7 +0.5
Norway rat rn6 +3.1% +92.2 +1.7 +0.5
Norway rat rn7 +3.2% +93.9 +1.6 +0.5
Chinese hamster criGri1 +3.2% +95.1 +1.8 +0.6
Golden hamster mesAur1 +3.0% +89.3 +1.8 +0.6
Prairie vole micOch1 +3.1% +90.0 +1.7 +0.5
Lesser Egyptian jerboa jacJac1 +3.7% +109.0 +2.1 +0.6
Damara mole-rat fukDam1 +3.5% +103.1 +1.8 +0.7
Naked mole-rat hetGla2 +3.4% +99.4 +1.7 +0.6
Brazilian guinea pig cavApe1 +4.0% +119.3 +2.1 +1.1
Domestic guinea pig cavPor3 +3.5% +103.5 +1.8 +0.6
Long-tailed chinchilla chiLan1 +3.6% +105.4 +1.8 +0.6
Degu octDeg1 +3.7% +109.3 +2.0 +0.6
American beaver casCan1 +3.2% +94.1 +1.5 +0.4
Ord's kangaroo rat dipOrd2 +3.0% +88.5 +2.0 +0.7
Thirteen-lined ground squirrel speTri2 +3.4% +100.7 +1.6 +0.4
Lagomorpha
American pika ochPri3 +3.0% +87.7 +1.6 +0.6
Rabbit oryCun2 +4.0% +117.6 +2.0 +0.8
Scandentia
Northern tree shrew tupBel1 +2.7% +79.9 +1.7 +1.3
Chinese tree shrew tupChi1 +4.0% +117.4 +1.9 +0.5
Dermoptera
Sunda flying lemur galVar1 +3.3% +97.0 +1.2 +0.4
Carnivora
Dog canFam3 +3.1% +91.2 +1.4 +0.4
Dog canFam4 +3.1% +92.0 +1.4 +0.4
Dog canFam5 +3.1% +91.3 +1.2 +0.2
Dog canFam6 +2.9% +86.5 +1.2 +0.4
Weddell seal lepWed1 +2.8% +82.0 +1.3 +0.4
Hawaiian monk seal neoSch1 +3.0% +88.7 +1.3 +0.4
Pacific walrus odoRosDiv1 +3.0% +87.4 +1.2 +0.3
Sea otter enhLutNer1 +3.0% +87.1 +1.3 +0.4
Domestic ferret musFur1 +3.1% +90.5 +1.3 +0.4
Giant panda ailMel1 +6.6% +194.7 +3.2 +0.8
Domestic cat felCat8 +3.2% +93.4 +1.4 +0.4
Domestic cat felCat9 +3.1% +92.7 +1.2 +0.2
Artiodactyla
Cattle bosTau8 +3.3% +98.5 +1.5 +0.3
Cattle bosTau9 +3.6% +105.6 +1.6 +0.4
American bison bisBis1 +3.3% +97.6 +1.5 +0.5
Sheep oviAri4 +3.6% +105.2 +1.6 +0.5
Chiru panHod1 +3.3% +97.3 +1.6 +0.6
Killer whale orcOrc1 +2.9% +86.3 +1.2 +0.4
Common bottlenose dolphin turTru2 +2.8% +82.5 +1.3 +0.4
Pig susScr11 +3.3% +97.2 +1.5 +0.3
Alpaca vicPac2 +2.7% +79.6 +1.2 +0.4
Chiroptera
David's myotis bat myoDav1 +2.5% +75.0 +1.6 +0.8
Little brown bat myoLuc2 +2.5% +72.3 +1.5 +0.8
Big brown bat eptFus1 +2.5% +73.0 +1.4 +0.5
Black flying fox pteAle1 +2.5% +74.7 +1.2 +0.4
Eulipotyphla
Star-nosed mole conCri1 +2.5% +72.6 +1.5 +0.8
Western European hedgehog eriEur2 +2.7% +78.7 +1.8 +0.7
European shrew sorAra2 +2.9% +85.4 +2.1 +1.0
Perissodactyla
Southern white rhinoceros cerSim1 +3.0% +87.2 +1.2 +0.3
Horse equCab3 +3.2% +93.2 +1.2 +0.3
Pholidota
Chinese pangolin manPen1 +2.4% +71.4 +1.3 +0.7
Afrotheria
Cape golden mole chrAsi1 +3.1% +90.1 +1.7 +0.5
Small Madagascar hedgehog echTel2 +2.8% +82.5 +1.8 +0.7
Cape elephant shrew eleEdw1 +3.1% +91.1 +1.8 +0.5
African savanna elephant loxAfr3 +3.5% +104.1 +1.6 +0.5
Aardvark oryAfe1 +3.4% +99.7 +1.7 +0.5
Florida manatee triMan1 +3.3% +98.7 +1.5 +0.4
Xenarthra
Nine-banded armadillo dasNov3 +3.7% +108.0 +1.7 +0.6
0.3 1 3 10 30
% of human genome
0 50 100
% of gained sequence
0 25
coverage gain (%)
0 10
coverage gain (%)
Transposable elements
Simple, tandem and other repeats
Non-repetitive

#### Supplementary Figure 1: Comparison of alignment coverage between make_lastz_chains and UCSC chains across 92 placental mammals.

Comparison of alignment coverage between pairwise alignment chains generated by make_lastz_chains (default settings, --aligner lastz) and UCSC, using human hg38 as the reference and 92 placental mammal assemblies as queries.

(A) Whole-genome alignment coverage, showing the number of additional reference bases covered by make_lastz_chains chains, the percentage relative to the 2,948.6 Mb of non-N sequence in the human reference genome, and a breakdown of additional sequence into transposable elements, simple and tandem repeats, and non-repetitive sequence.

(B, C) Additional coverage in exonic sequence from protein-coding genes (B) and coding sequence (C), showing the number of additional bases covered by make_lastz_chains chains and the percentage relative to the total exonic (137.7 Mb) and coding sequence (38.55 Mb).

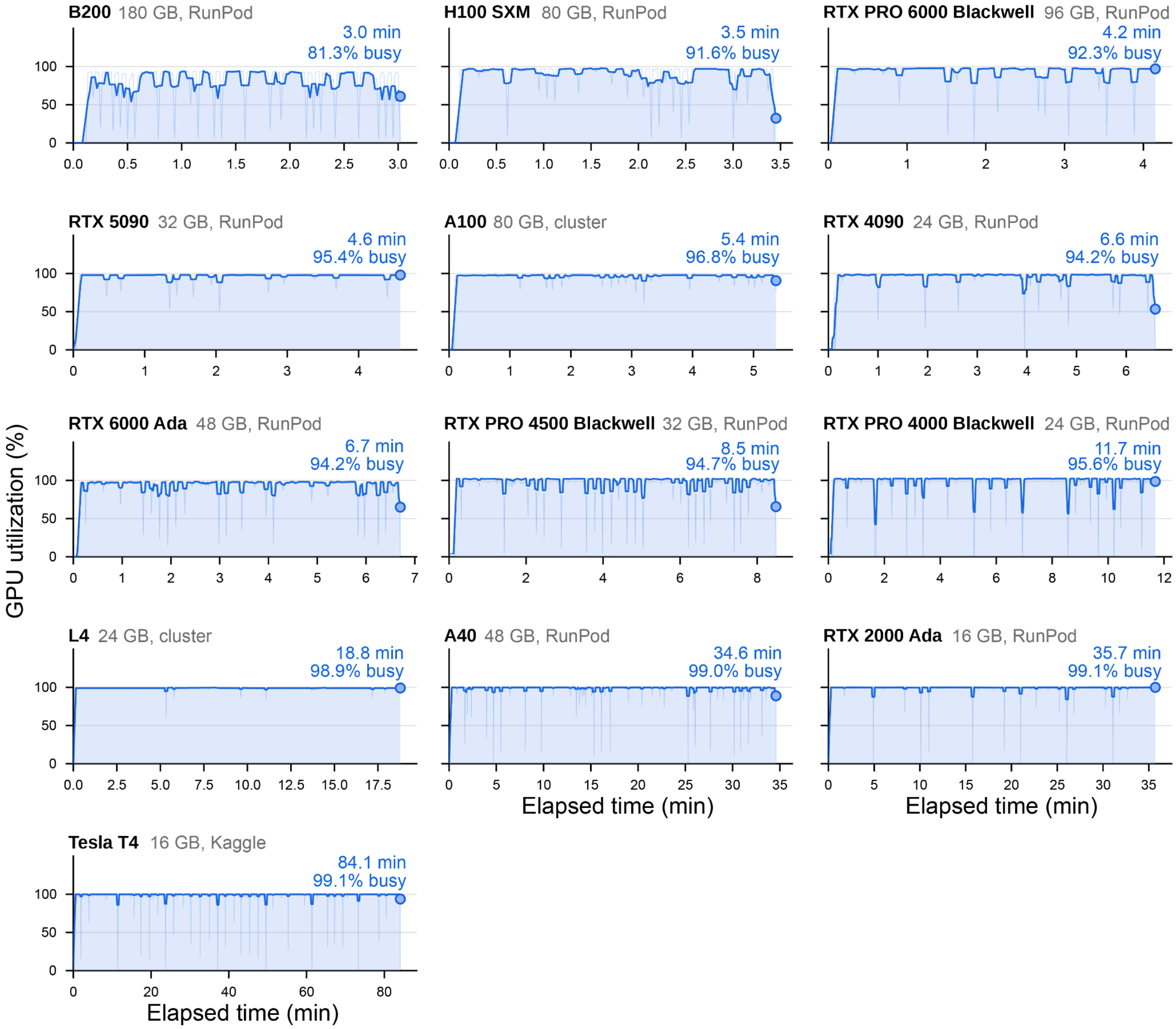


#### Supplementary Figure 2: GPU utilization of hspZ across GPU models and architectures.

All tests aligned the human (hg38) and mouse (mm39) genomes using hspZ with a single GPU. GPU utilization was sampled at 1 Hz using nvidia-smi and plotted as a rolling average, using time windows proportional to the total runtime (1/120 of the runtime) with a minimum of 5 sec and a maximum of 30 sec. GPU utilization exceeded 90% for all GPU models except the B200. GPU utilization for the A100 is also shown in the main text figure.

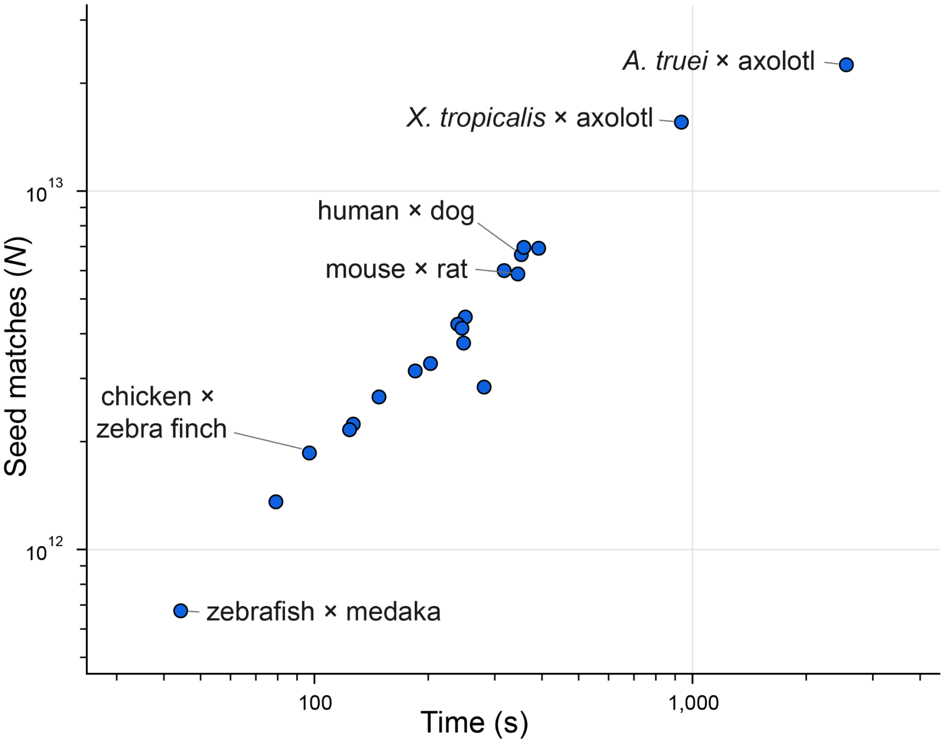


**Supplementary Figure 3: Runtime of hspZ scales approximately linearly with the number of seed hits.**

The plot shows the number of seed hits (Y-axis) against wall clock runtime (X-axis) for hspZ using a single NVIDIA A100 GPU, comparing alignments of 21 species pairs. Runtime increased approximately linearly with the number of seed hits.

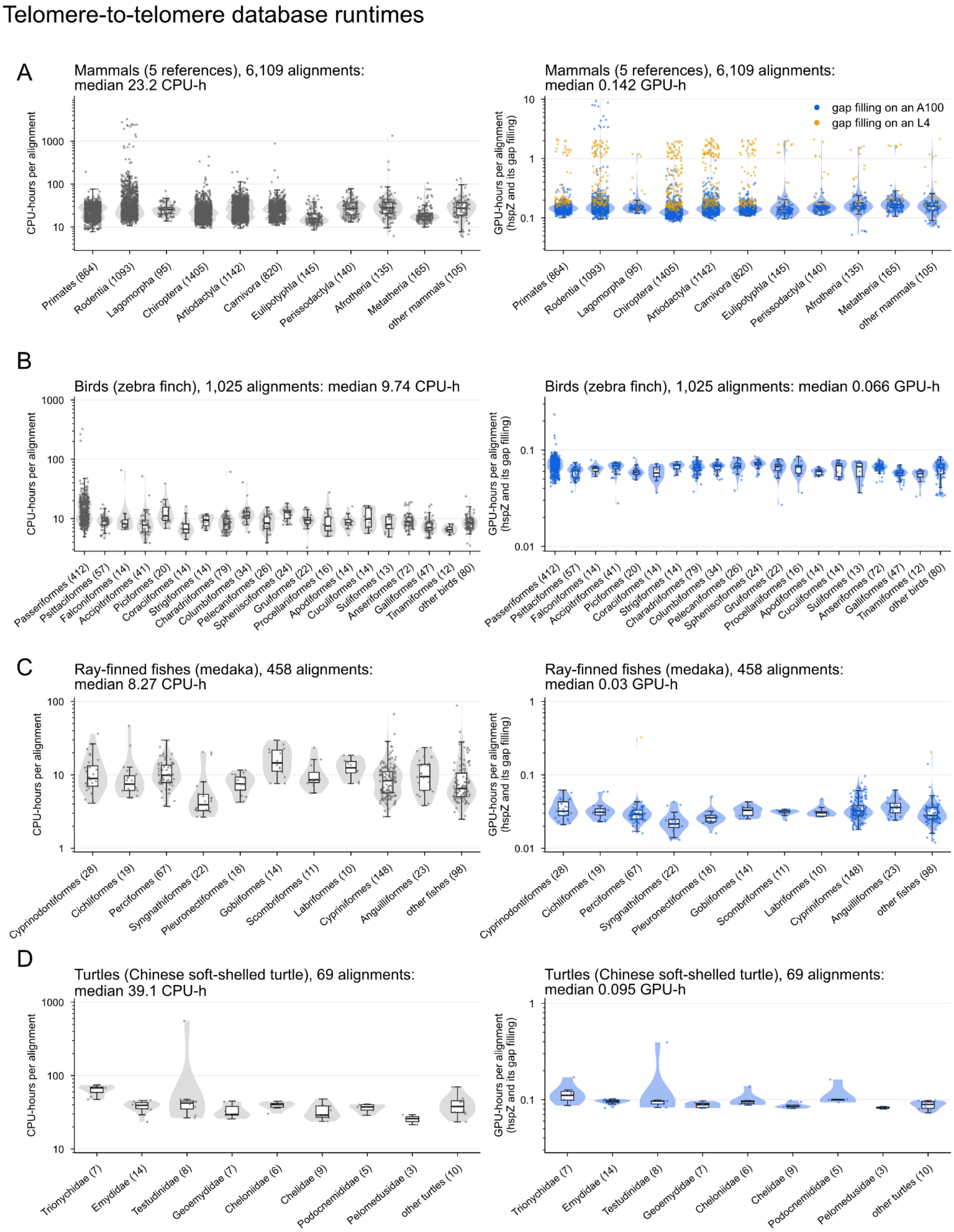


**Supplementary Figure 4: Runtime distributions for mammal, bird, turtle, and fish genome alignments.**

Distributions of total CPU (left) and GPU (right) runtimes for aligning 1,225 mammalian genomes (A), 1,025 bird genomes (B), 69 turtle genomes (C), and 458 fish genomes (D). Within each group, species are organized by taxonomic group, with the number of genome alignments per group indicated.
