## Supplementary Tables for "Rapid and robust pairwise genome alignment with high sensitivity"

Supplementary Table 1: Runtime of hspZ and downstream steps in the make_lastz_chains pipeline.

Supplementary Table 2: hspZ runtime across GPU architectures and speedup with increasing GPU count.

Supplementary Table 3: Runtime comparison of hspZ and KegAlign in single- and multi-GPU configurations.

Supplementary Table 4: Sensitivity comparison between make_lastz_chains and UCSC chains.

Supplementary Table 5: hspZ satellite unmasking runtimes.

Supplementary Table 6: Runtime of hspZ and downstream steps in the make_lastz_chains pipeline for species with large genome sizes.

Supplementary Table 7: Mammalian genomes aligned to the human, mouse, rat, naked mole rat, and Masai giraffe T2T assemblies.

Supplementary Table 8: Bird genomes aligned to the zebra finch T2T assembly.

Supplementary Table 9: Turtle genomes aligned to the Chinese soft-shelled turtle T2T assembly.

Supplementary Table 10: Fish genomes aligned to the medaka T2T assembly.

### Supplementary Table 1: Runtime of hspZ and downstream steps in the make_lastz_chains pipeline.

Runtime benchmarks were conducted for 21 pairs of vertebrate genomes, with hspZ running on a single NVIDIA A100 GPU and downstream pipeline steps running on a CPU cluster.

| | | | | Cumulative runtime (CPU-h/GPU-h) | | | | | | | |
|---|---|---|---|---|---|---|---|---|---|---|---|
| **Reference species** | **Reference genome** | **Query species** | **Query genome** | **hspZ (GPU)** | **LASTZ gapped extension** | **Chaining** | **Repeat filling (CPU)** | **Repeat filling (GPU)** | **Chain cleaning** | **Total CPU-h** | **Total GPU-h** |
| Human | hg38 (GCF_000001405.38) | Mouse | mm39 (GCF_000001635.27) | 0.09 | 80.6 | 10.0 | 2.61 | 0.05 | 0.16 | 93.41 | 0.14 |
| Human | hg38 (GCF_000001405.38) | Dog | canFam6 (GCF_000002285.5) | 0.1 | 49.1 | 5.9 | 0.59 | 0.02 | 0.07 | 55.79 | 0.12 |
| Human | hg38 (GCF_000001405.38) | Gray short-tailed opossum | monDom5 (GCF_000002295.2) | 0.11 | 110.2 | 10.9 | 0.5 | 0.03 | 0.06 | 121.85 | 0.14 |
| Human | hg38 (GCF_000001405.38) | Chicken | galGal6 (GCF_000002315.5) | 0.04 | 18.6 | 1.8 | 0.11 | 0.01 | 0.02 | 20.6 | 0.05 |
| Human | hg38 (GCF_000001405.38) | Zebrafish | danRer11 (GCF_000002035.6) | 0.05 | 75.3 | 4.5 | 0.82 | 0.04 | 0.25 | 80.86 | 0.09 |
| Mouse | mm39 (GCF_000001635.27) | Rat | rn7 (GCF_015227675.2) | 0.1 | 165.6 | 6.4 | 7.1 | 0.08 | 0.62 | 179.8 | 0.18 |
| Dog | canFam6 (GCF_000002285.5) | Cat | felCat9 (GCF_000181335.3) | 0.1 | 33.0 | 1.5 | 0.8 | 0.01 | 0.11 | 35.53 | 0.11 |
| Cow | bosTau9 (GCF_002263795.1) | Pig | susScr11 (GCF_000003025.6) | 0.09 | 42.1 | 4.0 | 0.74 | 0.02 | 0.12 | 46.97 | 0.11 |
| Greater mouse-eared bat | HLmyoMyo6 (GCA_014108235.1) | Pallas's mastiff bat | HLmolMol2 (GCA_014108415.1) | 0.07 | 139.4 | 3.1 | 1.86 | 0.04 | 0.56 | 145 | 0.11 |
| Chicken | galGal6 (GCF_000002315.5) | Zebra finch | taeGut2 (GCF_000151805.1) | 0.03 | 9.8 | 0.6 | 0.19 | 0.01 | 0.06 | 10.76 | 0.04 |
| American alligator | HLallMiss2 (GCF_030867095.1) | Saltwater crocodile | HLcroPor2 (GCF_001723895.1) | 0.07 | 40.3 | 2.1 | 0.4 | 0.01 | 0.15 | 43 | 0.08 |
| Saltwater crocodile | HLcroPor2 (GCF_001723895.1) | Gharial | HLgavGan1 (GCA_001723915.1) | 0.07 | 52.7 | 2.1 | 0.34 | 0.01 | 0.16 | 55.36 | 0.08 |
| Green sea turtle | HLcheMyd3 (GCF_015237465.2) | Painted turtle | HLchrPic4 (GCF_000241765.4) | 0.07 | 51.1 | 1.7 | 1 | 0.03 | 0.23 | 54.06 | 0.1 |
| Green sea turtle | HLcheMyd3 (GCF_015237465.2) | American alligator | HLallMiss2 (GCF_030867095.1) | 0.07 | 35.5 | 1.4 | 0.39 | 0.02 | 0.08 | 37.43 | 0.09 |
| Tuatara | HLsphPun1 (GCA_003113815.1) | Common wall lizard | HLpodMur1 (GCA_004329235.1) | 0.06 | 76.1 | 23.7 | 0.26 | 0.02 | 0.03 | 100.06 | 0.08 |
| Common wall lizard | HLpodMur1 (GCA_004329235.1) | Green anole | anoCar2 (GCA_000090745.1) | 0.02 | 11.1 | 3.9 | 0.48 | 0.02 | 0.03 | 15.51 | 0.04 |
| Common garter snake | HLthaSir1 (GCF_001077635.1) | Burmese python | HLpytBiv1 (GCF_000186305.1) | 0.04 | 28.3 | 4.3 | 0.22 | 0.01 | 0.04 | 32.87 | 0.05 |
| Western clawed frog | xenTro9 (GCF_000004195.3) | Tibetan frog | nanPar1 (GCF_000935625.1) | 0.04 | 31.5 | 3.6 | 0.83 | 0.07 | 0.1 | 36.09 | 0.11 |
| Coastal tailed frog | HLascTrue1A (GCF_040206685.1) | Western clawed frog | xenTro9 (GCF_000004195.3) | 0.08 | 495.5 | 104.8 | 2.54 | 0.05 | 0.92 | 603.88 | 0.13 |
| Western clawed frog | xenTro9 (GCF_000004195.3) | Axolotl | HLambMexi5 (GCF_040938575.1) | 0.26 | 4939.6 | 233.3 | 0.37 | 0.02 | 0.16 | 5173.7 | 0.28 |
| Coastal tailed frog | HLascTrue1A (GCF_040206685.1) | Axolotl | HLambMexi5 (GCF_040938575.1) | 0.71 | 13376.6 | 456.5 | 1.44 | 0.04 | 0.54 | 13835.75 | 0.75 |
| Zebrafish | danRer11 (GCF_000002035.6) | Medaka | oryLat2 (GCF_000313675.1) | 0.01 | 24.9 | 5.1 | 0.29 | 0.02 | 0.07 | 30.3 | 0.03 |
| | | | **Median** | **0.07** | **50.1** | **4.1** | **0.545** | **0.02** | **0.115** | **54.71** | **0.105** |

### Supplementary Table 2: hspZ runtime across GPU architectures and speedup with increasing GPU count.

Human and mouse genomes were aligned in all benchmarks.

GPU number, GPU time (s) and speedup are provided in columns J-L (grey background).

| GPU | Architecture | Compilation target (CUDA) | GPU class | GPU memory (GB) | Kernel path | Provider | Source | GPUs per node | GPUs used | Cumulative GPU time (s) | Speedup vs. 1 GPU (same node) |
|---|---|---|---|---|---|---|---|---|---|---|---|
| B200 | Blackwell | 10 | data centre | 180 | buckets + fold (L | RunPod (secure | b200x1 | 1 | 1 | 187.4 | 1 |
| H100 PCIe | Hopper | 9 | data centre | 80 | buckets + fold (L | Spheron | sph-h100x4 | 4 | 1 | 277.3 | 1 |
| H100 PCIe | Hopper | 9 | data centre | 80 | buckets + fold (L | Spheron | sph-h100x4 | 4 | 2 | 297.4 | 1.86 |
| H100 PCIe | Hopper | 9 | data centre | 80 | buckets + fold (L | Spheron | sph-h100x4 | 4 | 3 | 298 | 2.79 |
| H100 PCIe | Hopper | 9 | data centre | 80 | buckets + fold (L | Spheron | sph-h100x4 | 4 | 4 | 337.5 | 3.29 |
| H100 SXM | Hopper | 9 | data centre | 80 | buckets + fold (L | RunPod (secure | h100sxm-x2 | 2 | 1 | 208.1 | 1 |
| H100 SXM | Hopper | 9 | data centre | 80 | buckets + fold (L | RunPod (secure | h100sxm-x2 | 2 | 2 | 220.8 | 1.89 |
| RTX PRO 6000 Blackwell | Blackwell | 12 | workstation | 96 | buckets + fold (L | RunPod (secure | rtxpro6000x1 | 1 | 1 | 251.2 | 1 |
| RTX PRO 6000 Blackwell | Blackwell | 12 | workstation | 96 | buckets + fold (L | Spheron | sph-pro6000x8 | 8 | 1 | 276.3 | 1 |
| RTX PRO 6000 Blackwell | Blackwell | 12 | workstation | 96 | buckets + fold (L | Spheron | sph-pro6000x8 | 8 | 2 | 295.9 | 1.87 |
| RTX PRO 6000 Blackwell | Blackwell | 12 | workstation | 96 | buckets + fold (L | Spheron | sph-pro6000x8 | 8 | 4 | 343.3 | 3.22 |
| RTX PRO 6000 Blackwell | Blackwell | 12 | workstation | 96 | buckets + fold (L | Spheron | sph-pro6000x8 | 8 | 6 | 397.9 | 4.17 |
| RTX PRO 6000 Blackwell | Blackwell | 12 | workstation | 96 | buckets + fold (L | Spheron | sph-pro6000x8 | 8 | 8 | 410.5 | 5.39 |
| RTX 5090 | Blackwell | 12 | consumer | 32 | buckets + fold (L | RunPod (secure | rtx5090x2 | 2 | 1 | 276 | 1 |
| RTX 5090 | Blackwell | 12 | consumer | 32 | buckets + fold (L | RunPod (secure | rtx5090x2 | 2 | 2 | 284.1 | 1.94 |
| A100 PCIe | Ampere | 8 | data centre | 80 | buckets + fold (L | cluster (Sencken | node52 | 8 | 1 | 322.3 | 1 |
| A100 PCIe | Ampere | 8 | data centre | 80 | buckets + fold (L | cluster (Sencken | node52 | 8 | 2 | 344.6 | 1.87 |
| A100 PCIe | Ampere | 8 | data centre | 80 | buckets + fold (L | cluster (Sencken | node52 | 8 | 4 | 385 | 3.35 |
| A100 PCIe | Ampere | 8 | data centre | 80 | buckets + fold (L | cluster (Sencken | node52 | 8 | 6 | 404.5 | 4.78 |
| A100 PCIe | Ampere | 8 | data centre | 80 | buckets + fold (L | cluster (Sencken | node52 | 8 | 8 | 451.8 | 5.71 |
| A100 PCIe | Ampere | 8 | data centre | 80 | buckets + fold (L | cluster (Sencken | node52-pin48 | 8 | 2 | 336.2 | 1.92 |
| RTX 4090 | Ada Lovelace | 8.9 | consumer | 24 | buckets + fold (L | RunPod (secure | canary-4090x1 | 1 | 1 | 396.4 | 1 |
| RTX 4090 | Ada Lovelace | 8.9 | consumer | 24 | buckets + fold (L | RunPod (secure | rtx4090x4 | 4 | 1 | 426.2 | 1 |
| RTX 4090 | Ada Lovelace | 8.9 | consumer | 24 | buckets + fold (L | RunPod (secure | rtx4090x4 | 4 | 2 | 440.2 | 1.94 |
| RTX 4090 | Ada Lovelace | 8.9 | consumer | 24 | buckets + fold (L | RunPod (secure | rtx4090x4 | 4 | 4 | 504.6 | 3.38 |
| RTX 6000 Ada | Ada Lovelace | 8.9 | workstation | 48 | buckets + fold (L | RunPod (secure | rtx6000ada-x1 | 1 | 1 | 401.7 | 1 |
| RTX 6000 Ada | Ada Lovelace | 8.9 | workstation | 48 | buckets + fold (L | Spheron | sph-ada6000x8 | 8 | 1 | 446.4 | 1 |
| RTX 6000 Ada | Ada Lovelace | 8.9 | workstation | 48 | buckets + fold (L | Spheron | sph-ada6000x8 | 8 | 2 | 477.8 | 1.87 |
| RTX 6000 Ada | Ada Lovelace | 8.9 | workstation | 48 | buckets + fold (L | Spheron | sph-ada6000x8 | 8 | 4 | 516.3 | 3.46 |
| RTX 6000 Ada | Ada Lovelace | 8.9 | workstation | 48 | buckets + fold (L | Spheron | sph-ada6000x8 | 8 | 6 | 546.3 | 4.9 |
| RTX 6000 Ada | Ada Lovelace | 8.9 | workstation | 48 | buckets + fold (L | Spheron | sph-ada6000x8 | 8 | 8 | 573 | 6.23 |
| RTX PRO 4500 Blackwell | Blackwell | 12 | workstation | 32 | buckets + fold (L | RunPod (secure | rtxpro4500x1 | 1 | 1 | 509 | 1 |
| RTX PRO 4000 Blackwell | Blackwell | 12 | workstation | 24 | buckets + fold (L | RunPod (secure | rtxpro4000x1 | 1 | 1 | 702.6 | 1 |
| L4 | Ada Lovelace | 8.9 | data centre | 24 | buckets + fold (L | cluster (Sencken | clusterl4 | 1 | 1 | 1128.4 | 1 |
| A40 | Ampere | 8.6 | data centre | 48 | no buckets, no f | RunPod (secure | a40x1 | 1 | 1 | 2075.6 | 1 |
| RTX 2000 Ada | Ada Lovelace | 8.9 | workstation | 16 | buckets, no fold | RunPod (secure | rtx2000ada-x1 | 1 | 1 | 2143.6 | 1 |
| Tesla T4 | Turing | 7.5 | data centre | 16 | no buckets, no f | Kaggle (free note | kaggle-t4x2 | 2 | 1 | 5034.1 | 1 |
| Tesla T4 | Turing | 7.5 | data centre | 16 | no buckets, no f | Kaggle (free note | kaggle-t4x2 | 2 | 2 | 5627.8 | 1.79 |

| GPU | CPU model | CPU cores | Threads used | Host RAM (GiB) | Driver version | Kernel OS | Runs (n) | Wall time per run (s) | Mean wall time (s) | Min wall time (s) | Max wall time (s) | Wall time spread (%) | Parallel efficiency (%) |
|---|---|---|---|---|---|---|---|---|---|---|---|---|---|
| B200 | Intel(R) Xeon(R) 6972 | 192 | 192 | 1511 | 595.112.07 | Linux 6.8.0-14 | 2 | 182.0, 192.8 | 187.4 | 182 | 192.8 | 5.79 | 100 |
| H100 PCIe | AMD EPYC 9554 64- | 124 | 124 | 708 | 570.195.03 | Linux 6.14.0-3 | 1 | 277.3 | 277.3 | 277.3 | 277.3 | 0 | 100 |
| H100 PCIe | AMD EPYC 9554 64- | 124 | 124 | 708 | 570.195.03 | Linux 6.14.0-3 | 1 | 148.7 | 148.7 | 148.7 | 148.7 | 0 | 93.2 |
| H100 PCIe | AMD EPYC 9554 64- | 124 | 124 | 708 | 570.195.03 | Linux 6.14.0-3 | 1 | 99.3 | 99.3 | 99.3 | 99.3 | 0 | 93.1 |
| H100 PCIe | AMD EPYC 9554 64- | 124 | 124 | 708 | 570.195.03 | Linux 6.14.0-3 | 2 | 83.5, 85.2 | 84.4 | 83.5 | 85.2 | 2.03 | 82.2 |
| H100 SXM | AMD EPYC 9554 64- | 224 | 224 | 1511 | 595.112.07 | Linux 6.8.0-13 | 2 | 207.3, 208.9 | 208.1 | 207.3 | 208.9 | 0.78 | 100 |
| H100 SXM | AMD EPYC 9554 64- | 224 | 224 | 1511 | 595.112.07 | Linux 6.8.0-13 | 2 | 110.8, 110.0 | 110.4 | 110 | 110.8 | 0.73 | 94.3 |
| RTX PRO 6000 Blackwell | AMD EPYC 9355 32- | 128 | 128 | 2015 | 595.112.07 | Linux 6.8.0-14 | 2 | 250.2, 252.3 | 251.2 | 250.2 | 252.3 | 0.86 | 100 |
| RTX PRO 6000 Blackwell | Intel(R) Xeon(R) 677 | 192 | 192 | 1716 | 580.196.07 | Linux 6.11.0-10 | 1 | 276.3 | 276.3 | 276.3 | 276.3 | 0 | 100 |
| RTX PRO 6000 Blackwell | Intel(R) Xeon(R) 677 | 192 | 192 | 1716 | 580.196.07 | Linux 6.11.0-10 | 1 | 148 | 148 | 148 | 148 | 0 | 93.4 |
| RTX PRO 6000 Blackwell | Intel(R) Xeon(R) 677 | 192 | 192 | 1716 | 580.196.07 | Linux 6.11.0-10 | 1 | 85.8 | 85.8 | 85.8 | 85.8 | 0 | 80.5 |
| RTX PRO 6000 Blackwell | Intel(R) Xeon(R) 677 | 192 | 192 | 1716 | 580.196.07 | Linux 6.11.0-10 | 1 | 66.3 | 66.3 | 66.3 | 66.3 | 0 | 69.5 |
| RTX PRO 6000 Blackwell | Intel(R) Xeon(R) 677 | 192 | 192 | 1716 | 580.196.07 | Linux 6.11.0-10 | 2 | 49.8, 52.8 | 51.3 | 49.8 | 52.8 | 5.92 | 67.3 |
| RTX 5090 | AMD Ryzen 9 9950X | 32 | 32 | 123 | 595.112.07 | Linux 6.8.0-14 | 2 | 276.0, 276.0 | 276 | 276 | 276 | 0 | 100 |
| RTX 5090 | AMD Ryzen 9 9950X | 32 | 32 | 123 | 595.112.07 | Linux 6.8.0-14 | 2 | 142.1, 142.1 | 142.1 | 142.1 | 142.1 | 0.02 | 97.2 |
| A100 PCIe | AMD EPYC 7763 64- | 128 | 24 | 2003 | 595.71.05 | Linux 4.18.0-5 | 1 | 322.3 | 322.3 | 322.3 | 322.3 | 0 | 100 |
| A100 PCIe | AMD EPYC 7763 64- | 128 | 128 | 2003 | 595.71.05 | Linux 4.18.0-5 | 2 | 171.8, 172.9 | 172.3 | 171.8 | 172.9 | 0.63 | 93.5 |
| A100 PCIe | AMD EPYC 7763 64- | 128 | 128 | 2003 | 595.71.05 | Linux 4.18.0-5 | 2 | 96.7, 95.8 | 96.2 | 95.8 | 96.7 | 0.88 | 83.7 |
| A100 PCIe | AMD EPYC 7763 64- | 128 | 128 | 2003 | 595.71.05 | Linux 4.18.0-5 | 2 | 67.6, 67.2 | 67.4 | 67.2 | 67.6 | 0.64 | 79.7 |
| A100 PCIe | AMD EPYC 7763 64- | 128 | 128 | 2003 | 595.71.05 | Linux 4.18.0-5 | 2 | 56.3, 56.6 | 56.5 | 56.3 | 56.6 | 0.49 | 71.3 |
| A100 PCIe | AMD EPYC 7763 64- | 48 | 48 | 2003 | 595.71.05 | Linux 4.18.0-5 | 2 | 168.6, 167.6 | 168.1 | 167.6 | 168.6 | 0.57 | 95.9 |
| RTX 4090 | AMD EPYC 7532 32- | 64 | 64 | 503 | 595.112.07 | Linux 6.8.0-13 | 2 | 396.1, 396.7 | 396.4 | 396.1 | 396.7 | 0.14 | 100 |
| RTX 4090 | AMD EPYC 7282 16- | 64 | 64 | 881 | 595.112.07 | Linux 6.8.0-13 | 2 | 424.7, 427.8 | 426.2 | 424.7 | 427.8 | 0.73 | 100 |
| RTX 4090 | AMD EPYC 7282 16- | 64 | 64 | 881 | 595.112.07 | Linux 6.8.0-13 | 2 | 221.6, 218.6 | 220.1 | 218.6 | 221.6 | 1.34 | 96.8 |
| RTX 4090 | AMD EPYC 7282 16- | 64 | 64 | 881 | 595.112.07 | Linux 6.8.0-13 | 2 | 126.4, 125.9 | 126.2 | 125.9 | 126.4 | 0.35 | 84.5 |
| RTX 6000 Ada | AMD EPYC 75F3 32- | 128 | 128 | 503 | 595.112.07 | Linux 6.8.0-13 | 2 | 402.9, 400.6 | 401.7 | 400.6 | 402.9 | 0.58 | 100 |
| RTX 6000 Ada | Intel(R) Xeon(R) Gold | 104 | 104 | 629 | 595.91.07 | Linux 6.8.0-14 | 1 | 446.4 | 446.4 | 446.4 | 446.4 | 0 | 100 |
| RTX 6000 Ada | Intel(R) Xeon(R) Gold | 104 | 104 | 629 | 595.91.07 | Linux 6.8.0-14 | 1 | 238.9 | 238.9 | 238.9 | 238.9 | 0 | 93.4 |
| RTX 6000 Ada | Intel(R) Xeon(R) Gold | 104 | 104 | 629 | 595.91.07 | Linux 6.8.0-14 | 1 | 129.1 | 129.1 | 129.1 | 129.1 | 0 | 86.5 |
| RTX 6000 Ada | Intel(R) Xeon(R) Gold | 104 | 104 | 629 | 595.91.07 | Linux 6.8.0-14 | 1 | 91 | 91 | 91 | 91 | 0 | 81.7 |
| RTX 6000 Ada | Intel(R) Xeon(R) Gold | 104 | 104 | 629 | 595.91.07 | Linux 6.8.0-14 | 1 | 71.6 | 71.6 | 71.6 | 71.6 | 0 | 77.9 |
| RTX PRO 4500 Blackwell | AMD EPYC 7B13 64- | 256 | 256 | 503 | 595.112.07 | Linux 6.8.0-14 | 2 | 510.1, 507.9 | 509 | 507.9 | 510.1 | 0.43 | 100 |
| RTX PRO 4000 Blackwell | AMD EPYC 7352 24- | 48 | 48 | 125 | 595.112.07 | Linux 6.8.0-14 | 2 | 702.2, 703.0 | 702.6 | 702.2 | 703 | 0.11 | 100 |
| L4 | AMD EPYC 9655 96- | 8 | 8 | 755 | 595.71.05 | Linux 4.18.0-5 | 2 | 1127.6, 1129.2 | 1128.4 | 1127.6 | 1129.2 | 0.14 | 100 |
| A40 | Intel(R) Xeon(R) Gold | 96 | 96 | 503 | 595.112.07 | Linux 6.8.0-13 | 1 | 2075.6 | 2075.6 | 2075.6 | 2075.6 | 0 | 100 |
| RTX 2000 Ada | AMD EPYC 7443 24- | 48 | 48 | 251 | 595.112.07 | Linux 6.8.0-13 | 1 | 2143.6 | 2143.6 | 2143.6 | 2143.6 | 0 | 100 |
| Tesla T4 | Intel(R) Xeon(R) CPU | 4 | 4 | 31 | 580.178.04 | Linux 6.18.55+ | 2 | 5046.5, 5021.7 | 5034.1 | 5021.7 | 5046.5 | 0.49 | 100 |
| Tesla T4 | Intel(R) Xeon(R) CPU | 4 | 4 | 31 | 580.178.04 | Linux 6.18.55+ | 2 | 2775.1, 2852.7 | 2813.9 | 2775.1 | 2852.7 | 2.76 | 89.5 |

| GPU | Output digest | Identical to A100 output | Segment files | Output size (bytes) | Peak host RSS (GB) | GPU utilization (%) | Peak GPU memory (GB) | GPU power (W) | GPU energy (Wh) | Cost (USD/GPU-hour) | Download time (s) | Total cost (USD) |
|---|---|---|---|---|---|---|---|---|---|---|---|---|
| B200 | 5e52f8158dc8 | yes | 3864 | 865049792 | 19.2 | 78.7 | 15 | 644 | 33.5 | 7.99 | 251 | 0.97 |
| H100 PCIe | 5e52f8158dc8 | yes | 3864 | 865049792 | 19 | 91.8 | 14.7 | 327 | 25.3 | 2.2 | 32 | 0.19 |
| H100 PCIe | 5e52f8158dc8 | yes | 3864 | 865049792 | 20.5 | 90.5 | 14.6 | 618 | 25.5 | 2.2 | 32 | 0.22 |
| H100 PCIe | 5e52f8158dc8 | yes | 3864 | 865049792 | 22.1 | 91.3 | 14.6 | 915 | 25.3 | 2.2 | 32 | 0.24 |
| H100 PCIe | 5e52f8158dc8 | yes | 3864 | 865049792 | 22.2 | 89.8 | 14.8 | 1104 | 25.8 | 2.2 | 32 | 0.28 |
| H100 SXM | 5e52f8158dc8 | yes | 3864 | 865049792 | 19 | 91.5 | 14.9 | 530 | 30.7 | 4.39 | 104 | 0.38 |
| H100 SXM | 5e52f8158dc8 | yes | 3864 | 865049792 | 20.7 | 91.6 | 14.9 | 1028 | 31.5 | 4.39 | 104 | 0.52 |
| RTX PRO 6000 Blackwell | 5e52f8158dc8 | yes | 3864 | 865049792 | 19 | 93.6 | 14.9 | 448 | 31.3 | 2.69 | 41 | 0.22 |
| RTX PRO 6000 Blackwell | 5e52f8158dc8 | yes | 3864 | 865049792 | 18.9 | 88.5 | 14.9 | 415 | 32 | 1.11 | 51 | 0.1 |
| RTX PRO 6000 Blackwell | 5e52f8158dc8 | yes | 3864 | 865049792 | 20.4 | 88.1 | 14.9 | 775 | 31.8 | 1.11 | 51 | 0.12 |
| RTX PRO 6000 Blackwell | 5e52f8158dc8 | yes | 3864 | 865049792 | 22.1 | 83 | 14.9 | 1383 | 32.9 | 1.11 | 51 | 0.17 |
| RTX PRO 6000 Blackwell | 5e52f8158dc8 | yes | 3864 | 865049792 | 23.9 | 74.6 | 14.9 | 1837 | 34.1 | 1.11 | 51 | 0.22 |
| RTX PRO 6000 Blackwell | 5e52f8158dc8 | yes | 3864 | 865049792 | 24.9 | 79.2 | 14.9 | 2378 | 33.9 | 1.11 | 51 | 0.25 |
| RTX 5090 | 5e52f8158dc8 | yes | 3864 | 865049792 | 19.1 | 96.3 | 14.7 | 492 | 37.6 | 1.39 | 59 | 0.13 |
| RTX 5090 | 5e52f8158dc8 | yes | 3864 | 865049792 | 20.7 | 96.7 | 14.9 | 988 | 39 | 1.39 | 59 | 0.16 |
| A100 PCIe | 5e52f8158dc8 | yes | 3864 | 865221824 | | 96.8 | 14.6 | 287 | 25.8 | Pod's price; ru | 75 (median) | 0.23 |
| A100 PCIe | 5e52f8158dc8 | yes | 3864 | 865221824 | 20.7 | 94.2 | 14.7 | 562 | 26.9 | Pod's price; ru | 75 (median) | 0.29 |
| A100 PCIe | 5e52f8158dc8 | yes | 3864 | 865221824 | 22.4 | 87.9 | 14.8 | 1031 | 27.6 | Pod's price; ru | 75 (median) | 0.4 |
| A100 PCIe | 5e52f8158dc8 | yes | 3864 | 865221824 | 24.3 | 90.2 | 14.7 | 1491 | 28 | Pod's price; ru | 75 (median) | 0.5 |
| A100 PCIe | 5e52f8158dc8 | yes | 3864 | 865221824 | 28.7 | 88 | 14.8 | 1818 | 28.6 | Pod's price; ru | 75 (median) | 0.61 |
| A100 PCIe | 5e52f8158dc8 | yes | 3864 | 865221824 | 20.7 | 95.1 | 14.6 | 558 | 26.1 | Pod's price; ru | 75 (median) | 0.29 |
| RTX 4090 | 5e52f8158dc8 | yes | 3864 | 865049792 | 19 | 95 | 14.7 | 363 | 40 | 0.89 | 102 | 0.12 |
| RTX 4090 | 5e52f8158dc8 | yes | 3864 | 865049792 | 19.1 | 92.8 | 14.8 | 347 | 41.1 | 0.89 | 114 | 0.13 |
| RTX 4090 | 5e52f8158dc8 | yes | 3864 | 865049792 | 20.7 | 92.5 | 14.6 | 676 | 41.4 | 0.89 | 114 | 0.17 |
| RTX 4090 | 5e52f8158dc8 | yes | 3864 | 865049792 | 22.5 | 87.2 | 14.6 | 1205 | 42.4 | 0.89 | 114 | 0.24 |
| RTX 6000 Ada | 5e52f8158dc8 | yes | 3864 | 865049792 | 19 | 94.9 | 14.8 | 284 | 31.6 | 1.09 | 46 | 0.14 |
| RTX 6000 Ada | 5e52f8158dc8 | yes | 3864 | 865279168 | 19 | 93.1 | 14.8 | 286 | 35.5 | 0.78 | 25 | 0.1 |
| RTX 6000 Ada | 5e52f8158dc8 | yes | 3864 | 865279168 | 20.5 | 92.2 | 14.7 | 552 | 36.6 | 0.78 | 25 | 0.11 |
| RTX 6000 Ada | 5e52f8158dc8 | yes | 3864 | 865279168 | 22.2 | 91.7 | 14.6 | 1016 | 36.3 | 0.78 | 25 | 0.13 |
| RTX 6000 Ada | 5e52f8158dc8 | yes | 3864 | 865279168 | 24.4 | 90.6 | 14.8 | 1452 | 36.6 | 0.78 | 25 | 0.15 |
| RTX 6000 Ada | 5e52f8158dc8 | yes | 3864 | 865279168 | 24.7 | 82.3 | 14.6 | 1779 | 35.4 | 0.78 | 25 | 0.17 |
| RTX PRO 4500 Blackwell | 5e52f8158dc8 | yes | 3864 | 865049792 | 19 | 95 | 14.6 | 191 | 26.9 | 0.72 | 237 | 0.15 |
| RTX PRO 4000 Blackwell | 5e52f8158dc8 | yes | 3864 | 865049792 | 10.9 | 95.2 | 14.6 | 140 | 27.3 | 0.57 | 73 | 0.12 |
| L4 | 5e52f8158dc8 | yes | 3864 | 865221824 | 19 | 99 | 14.4 | 72 | 22.4 | Pod's price; ru | 75 (median) | 0.23 |
| A40 | 5e52f8158dc8 | yes | 3864 | 865049792 | 19.2 | 99 | 3.6 | 286 | 165.1 | 0.59 | 75 | 0.35 |
| RTX 2000 Ada | 8f1e8cf491a1 | no | 3864 | 865050065 | 11.5 | 99.1 | 3.9 | 68 | 40.5 | 0.24 | 61 | 0.15 |
| Tesla T4 | ed6623ec16a | no | 3864 | 865050565 | 19.1 | 99.3 | 3.4 | 67 | 93.9 | Pod's price; ru | 75 (median) | 0.34 |
| Tesla T4 | ed6623ec16a | no | 3864 | 865050565 | 18 | 99.1 | 3.3 | 130 | 101 | Pod's price; ru | 75 (median) | 0.39 |

### Supplementary Table 3: Runtime comparison of hspZ and KegAlign in single- and multi-GPU configurations.

Runtime benchmarks were conducted for three pairs of vertebrate genomes using one or multiple NVIDIA A100 GPUs for both tools.

| | | | | | GPU-h wall time | | |
|---|---|---|---|---|---|---|---|
| **Reference species** | **Reference genome** | **Query species** | **Query genome** | **Number of GPUs** | **hspZ** | **KegAlign** | **Speedup (x)** |
| Human | hg38 | Mouse | mm39 | 1 | 0.090 | 4.82 | 53.56 |
| Human | hg38 | Mouse | mm39 | 2 | 0.050 | 2.41 | 48.20 |
| Human | hg38 | Mouse | mm39 | 4 | 0.030 | 1.22 | 40.67 |
| Human | hg38 | Mouse | mm39 | 6 | 0.019 | 0.82 | 44.06 |
| Human | hg38 | Mouse | mm39 | 8 | 0.016 | 0.62 | 39.86 |
| Zebrafish | danRer11 | Medaka | oryLat2 | 1 | 0.010 | 0.52 | 52.00 |
| Chicken | galGal6 | Zebra finch | taeGut2 | 1 | 0.027 | 1.43 | 52.96 |

### Supplementary Table 4: Sensitivity comparison between make_lastz_chains and UCSC chains.

| | | | | | Total alignment coverage (bp) | | Total alignment coverage (% of reference) | | Net added alignments | | | | Breakdown of gained alignments (%) | | | Exonic alignment coverage (%) | | | CDS alignment coverage (%) | | |
|---|---|---|---|---|---|---|---|---|---|---|---|---|---|---|---|---|---|---|---|---|---|
| **Assembly** | **Species** | **Common name** | **Order** | **ucsc_settings** | **UCSC** | **make_lastz_chains** | **UCSC** | **make_lastz_chains** | **bp** | **percent** | **gained (bp)** | **lost (bp)** | **Transposons** | **Simple repeats** | **Non-repetitive** | **UCSC** | **make_lastz_chains** | **gain (%)** | **UCSC** | **make_lastz_chains** | **gain (%)** |
| panPan2 | Pan paniscus | Pygmy chimpanzee | Primates | primate_human_chimp | 2,735,804,142 | 2,760,776,910 | 92.782 | 93.629 | 24,972,768 | 0.847 | 29,207,955 | 4,235,187 | 65.82 | 13 | 21.18 | 97.011 | 97.527 | 0.516 | 97.356 | 98.205 | 0.848 |
| panPan3 | Pan paniscus | Pygmy chimpanzee | Primates | primate_human_chimp | 2,800,882,287 | 2,817,046,310 | 94.989 | 95.538 | 16,164,023 | 0.548 | 19,989,880 | 3,825,857 | 45.43 | 24.46 | 30.11 | 98.97 | 99.216 | 0.246 | 99.192 | 99.585 | 0.394 |
| panTro5 | Pan troglodytes | Chimpanzee | Primates | primate_human_chimp | 2,811,164,250 | 2,825,153,368 | 95.338 | 95.812 | 13,989,118 | 0.474 | 16,082,198 | 2,093,080 | 58.94 | 24.12 | 16.94 | 99.407 | 99.539 | 0.131 | 99.743 | 99.866 | 0.122 |
| panTro6 | Pan troglodytes | Chimpanzee | Primates | primate_human_chimp | 2,814,124,124 | 2,821,054,264 | 95.438 | 95.673 | 6,930,140 | 0.235 | 11,907,373 | 4,977,233 | 53.64 | 26.96 | 19.39 | 99.268 | 99.355 | 0.087 | 99.574 | 99.71 | 0.136 |
| gorGor5 | Gorilla gorilla gorilla | Western lowland gorilla | Primates | primate_human_chimp | 2,791,339,264 | 2,811,275,641 | 94.666 | 95.342 | 19,936,377 | 0.676 | 22,533,006 | 2,596,629 | 49.17 | 24.13 | 26.69 | 98.995 | 99.258 | 0.262 | 99.451 | 99.722 | 0.271 |
| gorGor6 | Gorilla gorilla gorilla | Western lowland gorilla | Primates | primate_human_chimp | 2,771,182,819 | 2,784,707,806 | 93.982 | 94.441 | 13,524,987 | 0.459 | 18,035,545 | 4,510,558 | 52.3 | 20.73 | 26.97 | 97.155 | 97.526 | 0.371 | 97.081 | 97.898 | 0.818 |
| ponAbe2 | Pongo abelii | Sumatran orangutan | Primates | primate_human_chimp | 2,629,461,242 | 2,703,443,209 | 89.176 | 91.685 | 73,981,967 | 2.509 | 77,039,279 | 3,057,312 | 77.45 | 5.9 | 16.65 | 96.41 | 97.468 | 1.057 | 97.31 | 98.694 | 1.384 |
| ponAbe3 | Pongo abelii | Sumatran orangutan | Primates | primate_human_chimp | 2,729,495,518 | 2,754,026,095 | 92.568 | 93.4 | 24,530,577 | 0.832 | 30,367,898 | 5,837,321 | 68.34 | 13.14 | 18.52 | 98.561 | 98.77 | 0.209 | 99.285 | 99.514 | 0.23 |
| nomLeu3 | Nomascus leucogenys | Northern white-cheeked gibbon | Primates | tuned | 2,550,002,258 | 2,607,439,219 | 86.481 | 88.429 | 57,436,961 | 1.948 | 62,417,847 | 4,980,886 | 81.57 | 4.21 | 14.22 | 94.976 | 95.852 | 0.876 | 96.815 | 97.692 | 0.877 |
| rheMac10 | Macaca mulatta | Rhesus monkey | Primates | primate_human_chimp | 2,513,529,602 | 2,621,449,200 | 85.244 | 88.904 | 107,919,598 | 3.66 | 116,553,804 | 8,634,206 | 81.31 | 4.78 | 13.91 | 96.481 | 97.562 | 1.081 | 99.069 | 99.534 | 0.465 |
| rheMac8 | Macaca mulatta | Rhesus monkey | Primates | primate_human_chimp | 2,495,190,998 | 2,612,863,858 | 84.622 | 88.613 | 117,672,860 | 3.991 | 124,573,572 | 6,900,712 | 79.68 | 4.69 | 15.63 | 96.027 | 97.374 | 1.347 | 98.768 | 99.43 | 0.661 |
| macFas5 | Macaca fascicularis | Crab-eating macaque | Primates | tuned | 2,528,490,045 | 2,609,854,732 | 85.751 | 88.511 | 81,364,687 | 2.759 | 89,092,614 | 7,727,927 | 87.65 | 2.79 | 9.56 | 96.335 | 97.14 | 0.804 | 99.004 | 99.306 | 0.303 |
| macNem1 | Macaca nemestrina | Pig-tailed macaque | Primates | primate_human_chimp | 2,467,170,719 | 2,599,975,970 | 83.672 | 88.176 | 132,805,251 | 4.504 | 139,299,549 | 6,494,298 | 79.17 | 4.7 | 16.13 | 95.672 | 97.291 | 1.62 | 98.621 | 99.419 | 0.798 |
| cerAty1 | Cercocebus atys | Sooty mangabey | Primates | primate_human_chimp | 2,476,050,130 | 2,603,190,501 | 83.973 | 88.285 | 127,140,371 | 4.312 | 133,833,337 | 6,692,966 | 77.89 | 4.66 | 17.46 | 95.728 | 97.362 | 1.634 | 98.436 | 99.407 | 0.972 |
| chlSab2 | Chlorocebus sabaeus | Green monkey | Primates | primate_human_chimp | 2,492,727,128 | 2,612,719,835 | 84.539 | 88.608 | 119,992,707 | 4.069 | 126,896,854 | 6,904,147 | 80.47 | 4.61 | 14.92 | 96.098 | 97.388 | 1.29 | 98.699 | 99.395 | 0.696 |
| manLeu1 | Mandrillus leucophaeus | Drill | Primates | primate_human_chimp | 2,436,635,267 | 2,557,385,890 | 82.636 | 86.731 | 120,750,623 | 4.095 | 126,783,864 | 6,033,241 | 78.98 | 4.51 | 16.5 | 93.235 | 95.024 | 1.79 | 95.676 | 97.484 | 1.808 |
| papAnu3 | Papio anubis | Olive baboon | Primates | default | 2,546,102,243 | 2,584,241,145 | 86.349 | 87.642 | 38,138,902 | 1.293 | 39,007,426 | 868,524 | 87.75 | 1.37 | 10.87 | 96.304 | 96.668 | 0.363 | 98.848 | 98.969 | 0.121 |
| rhiBie1 | Rhinopithecus bieti | Black snub-nosed monkey | Primates | primate_human_chimp | 2,452,978,750 | 2,583,756,308 | 83.191 | 87.626 | 130,777,558 | 4.435 | 137,258,418 | 6,480,860 | 79.91 | 4.7 | 15.4 | 95.353 | 96.92 | 1.568 | 98.176 | 99.209 | 1.033 |
| rhiRox1 | Rhinopithecus roxellana | Golden snub-nosed monkey | Primates | tuned | 2,511,630,716 | 2,604,441,508 | 85.18 | 88.327 | 92,810,792 | 3.148 | 100,924,826 | 8,114,034 | 88.58 | 2.63 | 8.79 | 95.981 | 96.912 | 0.93 | 98.773 | 99.186 | 0.412 |
| colAng1 | Colobus angolensis palliatus | Angolan colobus | Primates | primate_human_chimp | 2,414,212,702 | 2,544,288,236 | 81.876 | 86.287 | 130,075,534 | 4.411 | 136,536,473 | 6,460,939 | 79.05 | 4.3 | 16.65 | 93.158 | 95.1 | 1.942 | 95.961 | 97.886 | 1.924 |
| nasLar1 | Nasalis larvatus | Proboscis monkey | Primates | tuned | 2,204,611,620 | 2,297,857,038 | 74.767 | 77.93 | 93,245,418 | 3.162 | 98,960,072 | 5,714,654 | 84.13 | 2.22 | 13.65 | 87.317 | 88.981 | 1.664 | 92.41 | 94.016 | 1.606 |
| calJac3 | Callithrix jacchus | White-tufted-ear marmoset | Primates | tuned | 2,122,642,590 | 2,299,001,705 | 71.987 | 77.969 | 176,359,115 | 5.981 | 189,144,178 | 12,785,063 | 87.18 | 1.92 | 10.9 | 90.238 | 92.455 | 2.218 | 96.896 | 97.78 | 0.885 |
| calJac4 | Callithrix jacchus | White-tufted-ear marmoset | Primates | default | 2,267,038,515 | 2,327,249,884 | 76.885 | 78.927 | 60,211,369 | 2.042 | 65,615,866 | 5,404,497 | 88.34 | 1.31 | 10.34 | 93.094 | 93.655 | 0.561 | 98.526 | 98.585 | 0.059 |
| cebCap1 | Cebus imitator | White-faced sapajou | Primates | primate_human_chimp | 2,092,804,083 | 2,330,344,642 | 70.976 | 79.031 | 237,540,559 | 8.056 | 247,796,203 | 10,255,644 | 77.64 | 3.43 | 18.93 | 89.91 | 93.656 | 3.746 | 96.934 | 98.618 | 1.684 |
| saiBol1 | Saimiri boliviensis boliviensis | Bolivian squirrel monkey | Primates | tuned | 2,088,044,017 | 2,250,189,770 | 70.814 | 76.313 | 162,145,753 | 5.499 | 174,538,752 | 12,392,999 | 86.46 | 1.84 | 11.7 | 89.051 | 91.353 | 2.302 | 95.909 | 97.041 | 1.132 |
| aotNan1 | Aotus nancymaae | Mas night monkey | Primates | primate_human_chimp | 2,092,325,700 | 2,326,319,360 | 70.959 | 78.895 | 233,993,660 | 7.936 | 243,835,843 | 9,842,183 | 77.01 | 3.26 | 19.73 | 89.786 | 93.652 | 3.866 | 96.31 | 98.381 | 2.07 |
| tarSyr2 | Carlito syrichta | Philippine tarsier | Primates | tuned | 1,655,641,107 | 1,927,245,039 | 56.15 | 65.361 | 271,603,932 | 9.211 | 293,374,347 | 21,770,415 | 83.08 | 1.32 | 15.59 | 79.179 | 84.219 | 5.04 | 92.829 | 94.685 | 1.857 |
| eulFla1 | Eulemur flavifrons | Sclater's lemur | Primates | primate_human_chimp | 994,420,476 | 1,759,705,484 | 33.725 | 59.679 | 765,285,008 | 25.954 | 770,617,337 | 5,332,329 | 47.74 | 1.53 | 50.73 | 63.379 | 84.587 | 21.208 | 88.517 | 96.152 | 7.635 |
| eulMac1 | Eulemur macaco | Black lemur | Primates | primate_human_chimp | 1,005,932,236 | 1,776,204,735 | 34.115 | 60.238 | 770,272,499 | 26.123 | 775,853,643 | 5,581,144 | 47.78 | 1.51 | 50.72 | 63.78 | 84.937 | 21.157 | 89.122 | 96.41 | 7.288 |
| micMur3 | Microcebus murinus | Gray mouse lemur | Primates | primate_human_chimp | 887,260,515 | 1,795,170,949 | 30.091 | 60.882 | 907,910,434 | 30.791 | 912,376,106 | 4,465,672 | 47.32 | 1.46 | 51.21 | 60.497 | 85.422 | 24.925 | 88.193 | 96.813 | 8.62 |
| proCoq1 | Propithecus coquereli | Coquerel's sifaka | Primates | primate_human_chimp | 967,573,200 | 1,715,924,219 | 32.814 | 58.194 | 748,351,019 | 25.38 | 753,408,822 | 5,057,803 | 46.82 | 1.44 | 51.74 | 63.107 | 83.913 | 20.807 | 88.165 | 95.685 | 7.519 |
| otoGar3 | Otolemur garnettii | Small-eared galago | Primates | default | 1,573,656,220 | 1,692,723,823 | 53.369 | 57.407 | 119,067,603 | 4.038 | 124,068,562 | 5,000,959 | 77.79 | 0.87 | 21.33 | 81.022 | 82.983 | 1.961 | 95.487 | 96.05 | 0.563 |
| mm10 | Mus musculus | House mouse | Rodentia | default | 938,169,311 | 1,034,301,457 | 31.817 | 35.077 | 96,132,146 | 3.26 | 100,171,320 | 4,039,174 | 64.01 | 1.23 | 34.76 | 66.299 | 68.027 | 1.728 | 92.775 | 93.243 | 0.468 |
| mm39 | Mus musculus | House mouse | Rodentia | default | 939,316,731 | 1,035,906,390 | 31.856 | 35.132 | 96,589,659 | 3.276 | 100,622,009 | 4,032,350 | 63.75 | 1.26 | 34.98 | 66.316 | 68.022 | 1.706 | 92.846 | 93.312 | 0.466 |
| rn6 | Rattus norvegicus | Norway rat | Rodentia | default | 921,272,357 | 1,013,520,195 | 31.244 | 34.373 | 92,247,838 | 3.129 | 96,038,210 | 3,790,372 | 59.72 | 1.37 | 38.91 | 65.635 | 67.292 | 1.658 | 92.456 | 92.959 | 0.503 |
| rn7 | Rattus norvegicus | Norway rat | Rodentia | default | 931,875,548 | 1,025,817,885 | 31.604 | 34.79 | 93,942,337 | 3.186 | 97,925,221 | 3,982,884 | 61.12 | 1.37 | 37.51 | 66.008 | 67.644 | 1.636 | 92.81 | 93.266 | 0.456 |
| criGri1 | Cricetulus griseus | Chinese hamster | Rodentia | default | 983,017,229 | 1,078,087,248 | 33.338 | 36.562 | 95,070,019 | 3.224 | 98,988,538 | 3,918,519 | 63.61 | 1.18 | 35.22 | 65.639 | 67.45 | 1.811 | 91.178 | 91.75 | 0.572 |
| mesAur1 | Mesocricetus auratus | Golden hamster | Rodentia | default | 912,673,588 | 1,001,981,410 | 30.952 | 33.981 | 89,307,822 | 3.029 | 93,053,149 | 3,745,327 | 60.24 | 1.15 | 38.62 | 64.434 | 66.215 | 1.781 | 90.886 | 91.475 | 0.589 |
| micOch1 | Microtus ochrogaster | Prairie vole | Rodentia | default | 932,657,731 | 1,022,608,966 | 31.63 | 34.681 | 89,951,235 | 3.051 | 93,719,842 | 3,768,607 | 61.43 | 1.17 | 37.4 | 65.928 | 67.669 | 1.741 | 92.238 | 92.757 | 0.519 |
| jacJac1 | Jaculus jaculus | Lesser Egyptian jerboa | Rodentia | default | 1,013,713,694 | 1,122,743,468 | 34.379 | 38.077 | 109,029,774 | 3.698 | 112,831,072 | 3,801,298 | 67.85 | 0.99 | 31.16 | 66.912 | 69.019 | 2.106 | 91.75 | 92.376 | 0.625 |
| fukDam1 | Fukomys damarensis | Damara mole-rat | Rodentia | default | 1,306,861,403 | 1,409,922,271 | 44.321 | 47.816 | 103,060,868 | 3.495 | 107,309,794 | 4,248,926 | 73.57 | 0.89 | 25.55 | 71.245 | 73.087 | 1.842 | 91.16 | 91.86 | 0.7 |
| hetGla2 | Heterocephalus glaber | Naked mole-rat | Rodentia | default | 1,374,362,219 | 1,473,747,858 | 46.61 | 49.981 | 99,385,639 | 3.371 | 103,501,839 | 4,116,200 | 74.34 | 0.84 | 24.82 | 74.853 | 76.531 | 1.678 | 93.741 | 94.295 | 0.554 |
| cavApe1 | Cavia aperea | Brazilian guinea pig | Rodentia | default | 782,162,454 | 901,504,381 | 26.526 | 30.574 | 119,341,927 | 4.047 | 121,648,914 | 2,306,987 | 68.52 | 0.87 | 30.61 | 51.165 | 53.218 | 2.053 | 78.967 | 80.049 | 1.081 |
| cavPor3 | Cavia porcellus | Domestic guinea pig | Rodentia | default | 1,258,535,883 | 1,362,046,857 | 42.682 | 46.193 | 103,510,974 | 3.51 | 107,664,289 | 4,153,315 | 72.03 | 0.88 | 27.09 | 71.192 | 73.019 | 1.827 | 92.473 | 93.073 | 0.599 |
| chiLan1 | Chinchilla lanigera | Long-tailed chinchilla | Rodentia | default | 1,356,564,240 | 1,462,011,332 | 46.007 | 49.583 | 105,447,092 | 3.576 | 109,702,739 | 4,255,647 | 74.46 | 0.9 | 24.64 | 73.327 | 75.172 | 1.845 | 92.759 | 93.381 | 0.621 |
| octDeg1 | Octodon degus | Degu | Rodentia | default | 1,195,615,510 | 1,304,916,942 | 40.548 | 44.255 | 109,301,432 | 3.707 | 113,776,988 | 4,475,556 | 69.43 | 0.99 | 29.58 | 70.639 | 72.606 | 1.966 | 92.777 | 93.41 | 0.633 |
| casCan1 | Castor canadensis | American beaver | Rodentia | default | 1,397,236,832 | 1,491,310,467 | 47.386 | 50.576 | 94,073,635 | 3.19 | 98,106,425 | 4,032,790 | 74.32 | 0.98 | 24.71 | 76.777 | 78.294 | 1.517 | 94.353 | 94.763 | 0.409 |
| dipOrd2 | Dipodomys ordii | Ord's kangaroo rat | Rodentia | default | 974,882,424 | 1,063,380,615 | 33.062 | 36.064 | 88,498,191 | 3.001 | 92,260,945 | 3,762,754 | 62.83 | 1.26 | 35.9 | 65.212 | 67.177 | 1.965 | 91.228 | 91.88 | 0.652 |
| speTri2 | Ictidomys tridecemlineatus | Thirteen-lined ground squirrel | Rodentia | default | 1,432,061,402 | 1,532,762,993 | 48.567 | 51.982 | 100,701,591 | 3.415 | 104,712,826 | 4,011,235 | 75.59 | 0.86 | 23.55 | 76.172 | 77.763 | 1.591 | 93.807 | 94.255 | 0.449 |
| ochPri3 | Ochotona princeps | American pika | Lagomorpha | default | 998,631,622 | 1,086,363,002 | 33.868 | 36.843 | 87,731,380 | 2.975 | 91,225,074 | 3,493,694 | 62.65 | 0.94 | 36.41 | 65.091 | 66.739 | 1.647 | 91.343 | 91.957 | 0.614 |
| oryCun2 | Oryctolagus cuniculus | Rabbit | Lagomorpha | default | 1,274,145,042 | 1,391,723,649 | 43.211 | 47.199 | 117,578,607 | 3.988 | 121,402,593 | 3,823,986 | 73.74 | 0.8 | 25.46 | 70.032 | 71.996 | 1.965 | 90.09 | 90.931 | 0.841 |
| tupBel1 | Tupaia belangeri | Northern tree shrew | Scandentia | default | 1,039,157,782 | 1,119,081,021 | 35.242 | 37.953 | 79,923,239 | 2.711 | 82,850,793 | 2,927,554 | 64.9 | 0.93 | 34.16 | 59.341 | 61.07 | 1.729 | 78.607 | 79.862 | 1.256 |
| tupChi1 | Tupaia chinensis | Chinese tree shrew | Scandentia | default | 1,341,697,651 | 1,459,064,802 | 45.502 | 49.483 | 117,367,151 | 3.98 | 120,850,980 | 3,483,829 | 72.05 | 1.01 | 26.94 | 73.86 | 75.732 | 1.872 | 93.375 | 93.854 | 0.479 |
| galVar1 | Galeopterus variegatus | Sunda flying lemur | Dermoptera | default | 1,685,346,639 | 1,782,316,778 | 57.157 | 60.446 | 96,970,139 | 3.289 | 99,804,621 | 2,834,482 | 81.42 | 0.92 | 17.66 | 82.063 | 83.269 | 1.207 | 95.125 | 95.476 | 0.351 |
| canFam3 | Canis lupus familiaris | Dog | Carnivora | default | 1,496,433,999 | 1,587,592,152 | 50.75 | 53.842 | 91,158,153 | 3.092 | 95,039,426 | 3,881,273 | 74.22 | 0.91 | 24.86 | 77.348 | 78.729 | 1.382 | 94.34 | 94.743 | 0.403 |
| canFam4 | Canis lupus familiaris | Dog | Carnivora | default | 1,508,362,862 | 1,600,369,332 | 51.155 | 54.275 | 92,006,470 | 3.12 | 95,867,138 | 3,860,668 | 73.66 | 1.15 | 25.19 | 78.717 | 80.093 | 1.376 | 95.401 | 95.753 | 0.352 |
| canFam5 | Canis lupus familiaris | Dog | Carnivora | default | 1,504,852,656 | 1,596,165,572 | 51.036 | 54.132 | 91,312,916 | 3.097 | 99,968,050 | 8,655,134 | 71.87 | 0.91 | 27.23 | 78.627 | 79.826 | 1.199 | 95.31 | 95.549 | 0.239 |
| canFam6 | Canis lupus familiaris | Dog | Carnivora | default | 1,489,360,055 | 1,575,866,087 | 50.51 | 53.444 | 86,506,032 | 2.934 | 97,252,401 | 10,746,369 | 71.95 | 0.87 | 27.18 | 77.809 | 79.023 | 1.215 | 94.641 | 94.996 | 0.355 |
| lepWed1 | Leptonychotes weddellii | Weddell seal | Carnivora | default | 1,514,299,379 | 1,596,347,980 | 51.356 | 54.139 | 82,048,601 | 2.783 | 85,523,561 | 3,474,960 | 73.31 | 0.94 | 25.74 | 78.579 | 79.833 | 1.254 | 94.291 | 94.688 | 0.397 |
| neoSch1 | Neomonachus schauinslandi | Hawaiian monk seal | Carnivora | default | 1,542,514,724 | 1,631,249,266 | 52.313 | 55.322 | 88,734,542 | 3.009 | 92,382,511 | 3,647,969 | 75.33 | 0.9 | 23.77 | 79.961 | 81.253 | 1.292 | 95.446 | 95.802 | 0.357 |
| odoRosDiv1 | Odobenus rosmarus divergens | Pacific walrus | Carnivora | default | 1,546,898,825 | 1,634,265,010 | 52.462 | 55.425 | 87,366,185 | 2.963 | 90,946,572 | 3,580,387 | 74.95 | 0.96 | 24.09 | 80.224 | 81.462 | 1.237 | 95.552 | 95.86 | 0.308 |
| enhLutNer1 | Enhydra lutris nereis | Sea otter | Carnivora | default | 1,495,472,473 | 1,582,570,468 | 50.718 | 53.671 | 87,097,995 | 2.954 | 90,817,200 | 3,719,205 | 73.6 | 0.9 | 25.5 | 78.813 | 80.09 | 1.278 | 94.981 | 95.347 | 0.366 |
| musFur1 | Mustela putorius furo | Domestic ferret | Carnivora | default | 1,472,830,792 | 1,563,287,955 | 49.95 | 53.017 | 90,457,163 | 3.068 | 94,131,969 | 3,674,806 | 73.64 | 0.88 | 25.48 | 77.344 | 78.68 | 1.336 | 94.143 | 94.555 | 0.412 |
| ailMel1 | Ailuropoda melanoleuca | Giant panda | Carnivora | tuned | 1,430,940,381 | 1,625,665,709 | 48.529 | 55.133 | 194,725,328 | 6.604 | 210,622,722 | 15,897,394 | 71.39 | 1.35 | 27.25 | 76.77 | 79.993 | 3.223 | 93.969 | 94.783 | 0.814 |
| felCat8 | Felis catus | Domestic cat | Carnivora | default | 1,531,738,870 | 1,625,144,389 | 51.948 | 55.115 | 93,405,519 | 3.168 | 97,173,598 | 3,768,079 | 75.08 | 0.96 | 23.96 | 78.563 | 79.962 | 1.399 | 94.317 | 94.76 | 0.443 |
| felCat9 | Felis catus | Domestic cat | Carnivora | default | 1,534,594,145 | 1,627,292,472 | 52.044 | 55.188 | 92,698,327 | 3.144 | 102,132,610 | 9,434,283 | 73.42 | 0.9 | 25.68 | 80.074 | 81.276 | 1.203 | 95.724 | 95.939 | 0.215 |
| bosTau8 | Bos taurus | Cattle | Artiodactyla | default | 1,361,451,903 | 1,459,939,662 | 46.172 | 49.513 | 98,487,759 | 3.34 | 102,168,604 | 3,680,845 | 72.32 | 0.92 | 26.76 | 76.848 | 78.329 | 1.481 | 94.709 | 95.057 | 0.348 |
| bosTau9 | Bos taurus | Cattle | Artiodactyla | default | 1,362,532,460 | 1,468,156,490 | 46.209 | 49.791 | 105,624,030 | 3.582 | 109,854,001 | 4,229,971 | 69.33 | 0.96 | 29.71 | 77.331 | 78.932 | 1.601 | 95.076 | 95.511 | 0.435 |
| bisBis1 | Bison bison bison | American bison | Artiodactyla | default | 1,352,192,516 | 1,449,819,244 | 45.858 | 49.169 | 97,626,728 | 3.311 | 101,168,129 | 3,541,401 | 71.85 | 0.95 | 27.2 | 75.206 | 76.746 | 1.54 | 92.987 | 93.453 | 0.466 |
| oviAri4 | Ovis aries | Sheep | Artiodactyla | default | 1,349,962,761 | 1,455,134,968 | 45.783 | 49.35 | 105,172,207 | 3.567 | 112,996,762 | 7,824,555 | 67.6 | 0.86 | 31.54 | 76.237 | 77.81 | 1.572 | 93.884 | 94.39 | 0.506 |
| panHod1 | Pantholops hodgsonii | Chiru | Artiodactyla | default | 1,352,037,359 | 1,449,323,914 | 45.853 | 49.152 | 97,286,555 | 3.299 | 100,909,747 | 3,623,192 | 71.93 | 0.93 | 27.14 | 74.567 | 76.122 | 1.555 | 92.077 | 92.675 | 0.598 |
| orcOrc1 | Orcinus orca | Killer whale | Artiodactyla | default | 1,503,305,784 | 1,589,595,582 | 50.983 | 53.91 | 86,289,798 | 2.926 | 89,485,208 | 3,195,410 | 75.3 | 0.88 | 23.82 | 79.646 | 80.884 | 1.238 | 94.94 | 95.299 | 0.359 |
| turTru2 | Tursiops truncatus | Common bottlenose dolphin | Artiodactyla | default | 1,476,234,673 | 1,558,713,995 | 50.065 | 52.862 | 82,479,322 | 2.797 | 85,706,411 | 3,227,089 | 73 | 0.86 | 26.15 | 78.557 | 79.837 | 1.28 | 94.198 | 94.621 | 0.423 |
| susScr11 | Sus scrofa | Pig | Artiodactyla | default | 1,422,096,311 | 1,519,248,692 | 48.229 | 51.524 | 97,152,381 | 3.295 | 101,065,538 | 3,913,157 | 73.55 | 0.9 | 25.54 | 77.712 | 79.236 | 1.524 | 95.276 | 95.586 | 0.31 |
| vicPac2 | Vicugna pacos | Alpaca | Artiodactyla | default | 1,448,840,732 | 1,528,485,230 | 49.136 | 51.837 | 79,644,498 | 2.701 | 82,659,597 | 3,015,099 | 72.69 | 0.87 | 26.44 | 77.441 | 78.66 | 1.219 | 93.637 | 94.013 | 0.376 |
| myoDav1 | Myotis davidii | David's myotis bat | Chiroptera | default | 1,149,852,940 | 1,224,867,917 | 38.996 | 41.54 | 75,014,977 | 2.544 | 77,923,665 | 2,908,688 | 63.49 | 1.04 | 35.48 | 69.709 | 71.325 | 1.616 | 89.985 | 90.758 | 0.773 |
| myoLuc2 | Myotis lucifugus | Little brown bat | Chiroptera | default | 1,146,936,765 | 1,219,225,848 | 38.897 | 41.349 | 72,289,083 | 2.452 | 75,223,276 | 2,934,193 | 65.95 | 0.92 | 33.14 | 69.67 | 71.16 | 1.49 | 89.551 | 90.306 | 0.756 |
| eptFus1 | Eptesicus fuscus | Big brown bat | Chiroptera | default | 1,162,338,124 | 1,235,330,107 | 39.42 | 41.895 | 72,991,983 | 2.475 | 75,855,090 | 2,863,107 | 64.39 | 1 | 34.61 | 72.131 | 73.561 | 1.43 | 92.777 | 93.311 | 0.534 |
| pteAle1 | Pteropus alecto | Black flying fox | Chiroptera | default | 1,433,522,636 | 1,508,244,102 | 48.617 | 51.151 | 74,721,466 | 2.534 | 77,608,408 | 2,886,942 | 71.42 | 0.97 | 27.61 | 77.435 | 78.612 | 1.177 | 93.995 | 94.387 | 0.392 |
| conCri1 | Condylura cristata | Star-nosed mole | Eulipotyphla | default | 1,066,528,701 | 1,139,106,437 | 36.17 | 38.632 | 72,577,736 | 2.461 | 76,030,929 | 3,453,193 | 62.54 | 0.94 | 36.53 | 66.427 | 67.947 | 1.52 | 88.751 | 89.583 | 0.831 |
| eriEur2 | Erinaceus europaeus | Western European hedgehog | Eulipotyphla | default | 753,892,555 | 832,573,100 | 25.568 | 28.236 | 78,680,545 | 2.668 | 81,708,863 | 3,028,318 | 56.89 | 1.3 | 41.81 | 60.222 | 61.974 | 1.752 | 90.281 | 90.932 | 0.651 |
| sorAra2 | Sorex araneus | European shrew | Eulipotyphla | default | 799,233,701 | 884,597,280 | 27.105 | 30 | 85,363,579 | 2.895 | 88,550,126 | 3,186,547 | 54.51 | 1.42 | 44.07 | 56.963 | 59.082 | 2.119 | 87.958 | 88.955 | 0.997 |
| cerSim1 | Ceratotherium simum simum | Southern white rhinoceros | Perissodactyla | default | 1,674,281,878 | 1,761,529,542 | 56.782 | 59.741 | 87,247,664 | 2.959 | 90,158,049 | 2,910,385 | 78.39 | 0.83 | 20.78 | 82.461 | 83.634 | 1.173 | 95.755 | 96.044 | 0.289 |
| equCab3 | Equus caballus | Horse | Perissodactyla | default | 1,653,376,874 | 1,746,594,262 | 56.073 | 59.234 | 93,217,388 | 3.161 | 99,778,007 | 6,560,619 | 73.59 | 0.85 | 25.55 | 82.48 | 83.675 | 1.195 | 96.188 | 96.461 | 0.274 |
| manPen1 | Manis pentadactyla | Chinese pangolin | Pholidota | default | 1,335,578,416 | 1,406,964,606 | 45.295 | 47.716 | 71,386,190 | 2.421 | 74,294,609 | 2,908,419 | 69.36 | 0.97 | 29.67 | 71.746 | 73.002 | 1.256 | 87.89 | 88.585 | 0.695 |

**Supplementary Table 4: Sensitivity comparison between make_lastz_chains and UCSC chains.**

| | | | | | Total alignment coverage (bp) | | Total alignment coverage (% of reference) | | Net added alignments | | | | Breakdown of gained alignments (%) | | | Exonic alignment coverage (%) | | | CDS alignment coverage (%) | | |
|---|---|---|---|---|---|---|---|---|---|---|---|---|---|---|---|---|---|---|---|---|---|
| **Assembly** | **Species** | **Common name** | **Order** | **ucsc_settings** | **UCSC** | **make_lastz_chains** | **UCSC** | **make_lastz_chains** | **bp** | **percent** | **gained (bp)** | **lost (bp)** | **Transposons** | **Simple repeats** | **Non-repetitive** | **UCSC** | **make_lastz_chains** | **gain (%)** | **UCSC** | **make_lastz_chains** | **gain (%)** |
| chrAsi1 | Chrysochloris asiatica | Cape golden mole | Afrotheria | default | 985,427,762 | 1,075,510,098 | 33.42 | 36.475 | 90,082,336 | 3.055 | 93,484,462 | 3,402,126 | 60.06 | 1 | 38.94 | 69.505 | 71.226 | 1.721 | 93.197 | 93.657 | 0.46 |
| echTel2 | Echinops telfairi | Small Madagascar hedgehog | Afrotheria | default | 868,491,586 | 950,947,620 | 29.454 | 32.251 | 82,456,034 | 2.796 | 85,757,420 | 3,301,386 | 57.4 | 1 | 41.6 | 62.815 | 64.573 | 1.758 | 89.649 | 90.343 | 0.694 |
| eleEdw1 | Elephantulus edwardii | Cape elephant shrew | Afrotheria | default | 793,308,744 | 884,446,865 | 26.904 | 29.995 | 91,138,121 | 3.091 | 93,935,976 | 2,797,855 | 54.29 | 1.02 | 44.69 | 64.711 | 66.507 | 1.796 | 91.755 | 92.281 | 0.527 |
| loxAfr3 | Loxodonta africana | African savanna elephant | Afrotheria | default | 1,337,085,713 | 1,441,216,003 | 45.346 | 48.878 | 104,130,290 | 3.531 | 107,492,216 | 3,361,926 | 70.97 | 0.86 | 28.16 | 76.235 | 77.815 | 1.581 | 93.579 | 94.031 | 0.452 |
| oryAfe1 | Orycteropus afer afer | Aardvark | Afrotheria | default | 1,200,856,470 | 1,300,540,264 | 40.726 | 44.107 | 99,683,794 | 3.381 | 103,273,997 | 3,590,203 | 65.86 | 0.96 | 33.17 | 74.043 | 75.727 | 1.684 | 93.588 | 94.085 | 0.497 |
| triMan1 | Trichechus manatus latirostris | Florida manatee | Afrotheria | default | 1,340,867,409 | 1,439,534,287 | 45.474 | 48.82 | 98,666,878 | 3.346 | 101,906,738 | 3,239,860 | 70.36 | 0.87 | 28.77 | 77.089 | 78.575 | 1.486 | 94.319 | 94.69 | 0.372 |
| dasNov3 | Dasypus novemcinctus | Nine-banded armadillo | Xenarthra | default | 1,343,403,078 | 1,451,402,742 | 45.56 | 49.223 | 107,999,664 | 3.663 | 111,585,759 | 3,586,095 | 71.62 | 0.84 | 27.54 | 74.613 | 76.331 | 1.718 | 92.842 | 93.414 | 0.572 |

### Supplementary Table 5: hspZ satellite unmasking runtimes.

Satellite unmasking benchmarks were conducted for human (reference) and mouse (query) genomes at different satellite unmasking fractions using one NVIDIA A100 GPU for both tools.

| Satellites unmasked | Tool | Wall time (s) | card busy | output | No. of HSPs | No. of HSPs outside satellites | Speedup to KegAlign |
| --- | --- | --- | --- | --- | --- | --- | --- |
| 0% | hspZ | 456.9 s (7.6 min) | 91.50% | 0.85 GB | 12,991,981 | 12,829,546 | 52.9 |
| 5% | hspZ | 563.1 s (9.4 min) | 84.00% | 21.1 GB | 323,347,775 | 12,830,712 | 43.5 |
| 10% | hspZ | 1,113.5 s (18.6 min) | 65.90% | 97.3 GB | 1,490,372,729 | 12,831,525 | 22.9 |
| 15% | hspZ | 2,203.4 s (36.7 min) | 55.30% | 225.7 GB | 3,448,731,179 | 12,832,559 | 12.3 |
| 0% | KegAlign | 24,169 s (6 h 43 min) | 97.80% | 0.84 GB | 12,981,398 | 12,819,035 | |
| 5% | KegAlign | 24,511 s (6 h 49 min) | 97.60% | 21.1 GB | 323,068,244 | 12,820,201 | |
| 10% | KegAlign | 25,483 s (7 h 5 min) | 97.10% | 97.1 GB | 1,487,255,364 | 12,821,008 | |
| 15% | KegAlign | 27,057 s (7 h 31 min) | 96.30% | 225.0 GB | 3,439,710,948 | 12,822,045 | |

### Supplementary Table 6: Runtime of hspZ and downstream steps in the make_lastz_chains pipeline for species with large genome sizes.

Runtime benchmarks were conducted on a single NVIDIA A100 GPU and downstream pipeline steps running on a CPU cluster.

For the lungfishes, we ran hspZ on eight GPUs, set K=4500, and did not continue with chaining. For this alignment, the cumulative GPU time is calculated as wall clock time multiplied by 8 GPUs (column G).

Cumulative runtimes for the hspZ-CPU step, LASTZ gapped extension, chaining, repeat filling and chain cleaning are reported in columns H-L.

For pine trees and lungfishes, we included only assembled chromosomes and excluded unplaced scaffolds; therefore, we list the size of the genome used for each alignment.

| | | | | | | Cumulative runtime (CPU-h/GPU-h) | | | | | | |
|---|---|---|---|---|---|---|---|---|---|---|---|---|
| **Reference species** | **Reference genome** | **Reference genome size (Gb)** | **Query species** | **Query genome** | **Query genome size (Gb)** | **hspZ (GPU-h)** | **hspZ (CPU-h)** | **LASTZ gapped extension** | **Chaining** | **Repeat filling** | **Chain cleaning** | **Total CPU-h** |
| *Ascaphus truei* (Coastal tailed frog) | GCF_040206685.1 | 3.72 | *Ambystoma mexicanum* (Axolotl) | GCF_040938575.1 | 29.12 | 0.71 | 17 | 13,377 | 456.5 | 2.5 | 0.5 | 13,853 |
| *Triticum aestivum* (Bread wheat) | GCF_018294505.1 | 14.23 | *Avena sativa* (Oats) | GCA_951802345.1 | 10.82 | 0.56 | 13 | 937 | 28.4 | 32.5 | 5.8 | 1,017 |
| *Pinus tabuliformis* (Southern Chinese pine) | GCF_031772625.1 | 24.41 | *Pinus albicaulis* (Whitebark pine) | GCA_034641835.3 | 24.08 | 1.66 | 40 | 163 | 3.5 | 3.4 | 0.4 | 210 |
| *Lepidosiren paradoxa* (South American lungfish) | GCA_040581445.1 | 82.27 | *Protopterus annectens* (West African lungfish) | GCA_040939525.1 | 39.62 | 32.64 | 261 | 92,092 | - | - | - | 92,353 |

### Supplementary Table 7: Mammalian genomes aligned to the human, mouse, rat, naked mole rat, and Masai giraffe T2T assemblies.

Reference species are in bold.

| Assembly name | Species | Common name | Other species names | Species Taxonomy ID | Taxonomic Lineage | NCBI accession | Source of assembly | NCBI assembly name | NCBI assembly status | Submission date | Submitter organization | contig N50 (bp) | scaffold N50 (bp) |
|---|---|---|---|---|---|---|---|---|---|---|---|---|---|
| HLaciJub2 | Acinonyx jubatus | cheetah | | 32536 | Mammalia; Theria; Euth | GCA_003709585.1 | NCBI | Aci_jub_2 | Scaffold | 22.10.18 | Felidae consortium | 179924 | 48500042 |
| HLaciJub3 | Acinonyx jubatus | cheetah | Felis jubata | 32536 | Mammalia; Theria; Euth | GCF_027475565.1 | NCBI | VMU_Ajub_asm_v1.0 | Chromosome | 28.12.22 | University of Veterinary Med | 96827784 | 144444042 |
| HLacoCah1 | Acomys cahirinus | Egyptian spiny mouse | Acomys airensis,Ac | 10068 | Mammalia; Theria; Euth | GCA_004027535.1 | NCBI | AcoCah_v1_BIUU | Scaffold | 16.01.19 | Broad Institute | 42476 | 65411 |
| HLacoCah2 | Acomys cahirinus | Egyptian spiny mouse | Cairo spiny mouse, | 10068 | Mammalia; Theria; Euth | https://zenodo.org/recor | https://zenodo.org/record/7761277#.ZEKxiRVBwsw | | | 23.04.23 | | 57643754 | 127770522 |
| HLacoDim1 | Acomys dimidiatus | Eastern spiny mouse | | 60744 | Mammalia; Theria; Euth | GCA_907164435.1 | NCBI | mAcoDim1_REL_1905 | Chromosome | 06.07.21 | WELLCOME TRUST SANG | 33040 | 124365287 |
| HLacoDimi2 | Acomys dimidiatus | Eastern spiny mouse | Mus dimidiatus | 60744 | Mammalia; Theria; Euth | GCA_059469395.1 | NCBI | ASM5946939v1 | Chromosome | 16.07.26 | Lanzhou University | 5269000 | 127578217 |
| HLacoKem1 | Acomys kempi | Kemps spiny mouse | | 83762 | Mammalia; Theria; Euth | GCA_907164505.1 | NCBI | mAcoKem2_REL_1905 | Chromosome | 06.07.21 | WELLCOME TRUST SANG | 33625 | 125230826 |
| HLacoMin1 | Acomys minous | Crete spiny mouse | | 83528 | Mammalia; Theria; Euth | GCA_964271855.1 | NCBI | mAcoMin1 | Chromosome | 03.10.24 | Genoscope CEA | 29281624 | 122851966 |
| HLacoPer1 | Acomys percivali | Percivals spiny mouse | | 83527 | Mammalia; Theria; Euth | GCA_907169655.1 | NCBI | mAcoPer2_REL_1905 | Chromosome | 06.07.21 | WELLCOME TRUST SANG | 26477 | 126270630 |
| HLacoRus1 | Acomys russatus | golden spiny mouse | | 60746 | Mammalia; Theria; Euth | GCA_903995435.1 | NCBI | mAcoRus1.1 | Chromosome | 21.08.20 | SC | 4450755 | 66475698 |
| HLaddNas1 | Addax nasomaculatus | Addax | | 59515 | Mammalia; Theria; Euth | GCA_019593525.1 | NCBI | ASM1959352v1 | Scaffold | 13.08.21 | University of Potsdam | 17026 | 20757513 |
| HLaepMel1 | Aepyceros melampus | impala | | 9897 | Mammalia; Theria; Euth | GCA_006408695.1 | NCBI | IMP | Scaffold | 24.06.19 | Northwestern Polytechnical | 82459 | 344542 |
| HLailMel2 | Ailuropoda melanoleuca | giant panda | | 9646 | Mammalia; Theria; Euth | GCA_002007445.2 | NCBI | ASM200744v2 | Chromosome | 20.04.20 | Institute of Zoology, Chinese | 127363 | 129245720 |
| HLailMel3 | Ailuropoda melanoleuca | giant panda | | 9646 | Mammalia; Theria; Euth | GCA_029963865.1 | NCBI | CPB_AME_v1 | Chromosome | 12.05.23 | Sichuan Key Laboratory of C | 28556066 | 134169173 |
| HLailFul2 | Ailurus fulgens | lesser panda | red panda | 9649 | Mammalia; Theria; Euth | DNA Zoo Consortium | DNA Zoo Consortium | | | 05.07.20 | | 97931 | 143796361 |
| HLalcAlc1 | Alces alces | Eurasian elk | european elk,elk, m | 9852 | Mammalia; Theria; Euth | GCA_007570765.1 | NCBI | GSC_moose_1.0 | Scaffold | 12.07.19 | Canada's Genomic Enterpris | 45090 | 4131188 |
| HLaleFor1 | Alexandromys fortis | Reed vole | Microtus fortis | 100897 | Mammalia; Theria; Euth | GCF_014885135.2 | NCBI | M_Fortis_MF-2015_v1.1 | Scaffold | 13.10.20 | Shanghai Institute for Biolog | 90683 | 9992017 |
| HLmicFor1 | Alexandromys fortis | reed vole | Microtus fortis | 100897 | Mammalia; Theria; Euth | GCA_014885135.1 | NCBI | M_Fortis_MF-2015_v1 | Scaffold | 13.10.20 | Shanghai Institute for Biolog | 90682 | 9992017 |
| HLaleFort2 | Alexandromys fortis | Reed vole | Microtus fortis | 100897 | Mammalia; Theria; Euth | GCA_056956815.1 | NCBI | ASM5695681v1 | Chromosome | 28.04.26 | Shaanxi Normal University | 76227475 | 91417832 |
| HLaleOec1 | Alexandromys oeconomus | Root vole | tundra vole,Microtu | 2162900 | Mammalia; Theria; Euth | GCA_963919705.1 | NCBI | Aoec_v1 | Scaffold | 20.12.23 | NORWEGIAN UNIVERSITY | 60754688 | 60754688 |
| HLmicOec1 | Alexandromys oeconomus | root vole | Microtus oeconomu | 64717 | Mammalia; Theria; Euth | GCA_007455595.1 | NCBI | ASM745559v1 | Scaffold | 25.07.19 | Groningen Institute for Evolu | 51221 | 114768 |
| HLallNig1 | Allenopithecus nigroviridis | Allens swamp monkey | | 54135 | Mammalia; Theria; Euth | DNA Zoo Consortium | DNA Zoo Consortium | | | 11.07.20 | | 47878 | 115073448 |
| HLaloCara1 | Alouatta caraya | Black howler monkey | Simia caraya | 9502 | Mammalia; Theria; Euth | GCA_963575295.1 | NCBI | PGDP_AloCar | Scaffold | 02.11.23 | IBE(CSIC-UNIVERSITAT PO | 32391 | 32393 |
| HLaloDisc1 | Alouatta discolor | Spixs red-handed howler | Mycetes discolor | 2905217 | Mammalia; Theria; Euth | GCA_059577455.1 | NCBI | A_belzebul_3273_HM | Contig | 22.07.26 | Duke University | 19809336 | 19809336 |
| HLaloCar1 | Alouatta macconnelli | red howler monkey | | 198115 | Mammalia; Theria; Euth | https://ngdc.cncb.ac.cn/g | https://ngdc.cncb.ac.cn/gwh/Assembly/130756/show; Ningyawen | | | 21.05.22 | | 112554496 | 112554496 |
| HLaloPal1 | Alouatta palliata | mantled howler monkey | | 30589 | Mammalia; Theria; Euth | GCA_004027835.1 | NCBI | AloPal_v1_BIUU | Scaffold | 16.01.19 | Broad Institute | 51304 | 72427 |
| HLambHott1A | Amblysomus hottentotus | Hottentot golden mole | Sorex hottentotus | 9391 | Mammalia; Theria; Euth | GCA_054824725.1 | NCBI | mAmbHot1.hap1 | Scaffold | 29.01.26 | Vertebrate Genomes Project | 59459156 | 96331173 |
| HLammLer1 | Ammotragus lervia | aoudad | Barbary sheep | 9899 | Mammalia; Theria; Euth | GCA_002201775.1 | NCBI | ALER1.0 | Scaffold | 20.06.17 | Northwest A&F University | 52017 | 1301762 |
| HLanoDerb1A | Anomalurus derbianus | Lord Derbys scaly-tailed squirrel | | 2022012 | Mammalia; Theria; Euth | GCA_058744715.1 | NCBI | mAnoDer1.hap1 | Chromosome | 02.07.26 | Vertebrate Genomes Project | 94461626 | 112379849 |
| HLanoCau1 | Anoura caudifer | tailed tailless bat | | 27642 | Mammalia; Theria; Euth | GCA_004027475.1 | NCBI | AnoCau_v1_BIUU | Scaffold | 16.01.19 | Broad Institute | 143417 | 185021 |
| HLantFla1 | Antechinus flavipes | yellow-footed antechinus | | 38775 | Mammalia; Theria; Meta | GCA_016432865.1 | NCBI | AdamAnt | Chromosome | 29.12.20 | Nanjing Normal University | 51843704 | 636717922 |
| HLantStu1 | Antechinus stuartii | brown antechinus | | 9283 | Mammalia; Theria; Meta | GCA_016696395.1 | NCBI | USYD_AStu_M | Scaffold | 15.01.21 | University of Sydney | 77883 | 72733491 |
| HLantMar1 | Antidorcas marsupialis | springbok | | 59523 | Mammalia; Theria; Euth | GCA_006408585.1 | NCBI | SGB | Scaffold | 24.06.19 | Northwestern Polytechnical | 42749 | 694905 |
| HLantAme1 | Antilocapra americana | pronghorn | | 9891 | Mammalia; Theria; Euth | GCA_007570785.1 | NCBI | GSC_phorn_1.0 | Scaffold | 12.07.19 | Canada's Genomic Enterpris | 220431 | 18739554 |
| HLantAmer2 | Antilocapra americana | Pronghorn | Antilope americana | 9891 | Mammalia; Theria; Euth | GCA_051176615.2 | NCBI | mAntAme2_p1.2 | Scaffold | 30.04.26 | Canada's national platform f | 10625239 | 95982789 |
| HLantPal2 | Antrozous pallidus | pallid bat | | 9440 | Mammalia; Theria; Euth | GCA_027563665.1 | NCBI, Bat1K | | | 10.09.21 | | 41887785 | 114648712 |
| HLaonCin1 | Aonyx cinereus | Asian small-clawed otter | Amblonyx cinereus | 452597 | Mammalia; Theria; Euth | DNA Zoo Consortium | DNA Zoo Consortium | | | 10.04.21 | | 68934 | 130942447 |
| aotNan1 | Aotus nancymaae | Mas night monkey | Aotus nancymai | 37293 | Mammalia; Theria; Euth | GCF_000952055.2 | NCBI | Anan_2.0 | Scaffold | 09.06.17 | Baylor College of Medicine | 126456 | 8268663 |
| HLaplRuf1 | Aplodontia rufa | mountain beaver | sewellel | 51342 | Mammalia; Theria; Euth | GCA_004027875.1 | NCBI | AplRuf_v1_BIUU | Scaffold | 16.01.19 | Broad Institute | 33245 | 37811 |
| HLaplRufaPac2A | Aplodontia rufa pacifica | Mountain beaver | Anisonyx rufa,sewe | 1334829 | Mammalia; Theria; Euth | GCA_061613735.1 | NCBI | mAplRuf1.hap1 | Chromosome | 24.09.26 | Vertebrate Genomes Project | 70534826 | 135749452 |
| HLapoAgr1 | Apodemus agrarius | Eurasian field mouse | Mus agrarius,stripe | 39030 | Mammalia; Theria; Euth | GCA_964023405.1 | NCBI | mApoAgr2.1 | Chromosome | 12.04.24 | Centro Nacional de An√°lisis | 35188814 | 119125257 |
| HLapoSpe1 | Apodemus speciosus | Large Japanese field mouse | | 105296 | Mammalia; Theria; Euth | GCA_045298715.1 | NCBI | Apodemus_speciosus_asse | Scaffold | 08.09.24 | National Institute for Environ | 2358870 | 119829018 |
| HLapoSyl2 | Apodemus sylvaticus | European woodmouse | Long-tailed field mo | 10129 | Mammalia; Theria; Euth | GCF_947179515.1 | NCBI | mApoSyl1.1 | Chromosome | 28.10.22 | WELLCOME SANGER INST | 4449850 | 120938251 |
| HLarcAus1 | Arctocephalus australis | South American fur seal | | 161928 | Mammalia; Theria; Euth | CNGB Sequence Archiv | CNGB Sequence Archive | | | 16.10.21 | | 156290 | 140098749 |
| HLarcGaz2 | Arctocephalus gazella | antarctic fur seal | | 37190 | Mammalia; Theria; Euth | GCA_900642305.1 | NCBI | arcGaz3 | Scaffold | 08.02.19 | LMU | 537425 | 139181869 |
| HLarcGaze3A | Arctocephalus gazella | Antarctic fur seal | | 37190 | Mammalia; Theria; Euth | GCA_040869175.1 | NCBI | arcGaz4_h1 | Scaffold | 25.07.24 | Univeristy Bielefeld | 55559406 | 141635559 |
| HLarcTow1 | Arctocephalus townsendi | Guadalupe fur seal | | 161921 | Mammalia; Theria; Euth | DNA Zoo Consortium | DNA Zoo Consortium | | | 20.09.21 | | 60488 | 127156334 |
| HLartInt1A | Artibeus intermedius | common fruit-eating bat | Artibeus lituratus in | 51014 | Mammalia; Theria; Euth | GCA_038363145.1 | NCBI | mArtInt1.hap1 | Chromosome | 22.04.24 | Bat1K Project | 60026580 | 160430197 |
| HLartInt1B | Artibeus intermedius | common fruit-eating bat | Artibeus lituratus in | 51014 | Mammalia; Theria; Euth | GCA_038363225.1 | NCBI | mArtInt1.hap2 | Chromosome | 22.04.24 | Bat1K Project | 74638333 | 167574344 |
| HLartJam2 | Artibeus jamaicensis | Jamaican fruit-eating bat | | 9417 | Mammalia; Theria; Euth | GCA_014825515.1 | NCBI | WHU_Ajam_v2 | Scaffold | 30.09.20 | College of Life Sciences at W | 374929 | 2589479 |
| HLartJam3 | Artibeus jamaicensis | Jamaican fruit-eating bat | | 9417 | Mammalia; Theria; Euth | GCA_021234435.1 | NCBI, Diana Moreno | | | 10.09.21 | | 22092642 | 22092642 |
| HLartJama6 | Artibeus jamaicensis | Jamaican fruit-eating bat | | 9417 | Mammalia; Theria; Euth | GCA_057930005.1 | NCBI | ASM5793000v1 | Contig | 04.06.26 | Tulane University | 100067236 | 100067236 |
| HLartLit1A | Artibeus lituratus | Great fruit-eating bat | | 27634 | Mammalia; Theria; Euth | GCA_038363095.2 | NCBI | mArtLit.hap1 | Chromosome | 21.05.24 | Bat1K Project | 65515378 | 160301290 |
| HLartLit1B | Artibeus lituratus | Great fruit-eating bat | | 27634 | Mammalia; Theria; Euth | GCA_038363175.2 | NCBI | mArtLit1.hap2 | Chromosome | 17.05.24 | Bat1K Project | 60386740 | 164085409 |
| HLartLitu2A | Artibeus lituratus | Great fruit-eating bat | | 27634 | Mammalia; Theria; Euth | GCA_038363095.4 | NCBI | mArtLit1.hap1 | Chromosome | 01.05.25 | Bat1K Project | 65515378 | 160301290 |
| HLartLitu2B | Artibeus lituratus | Great fruit-eating bat | | 27634 | Mammalia; Theria; Euth | GCA_038363175.3 | NCBI | mArtLit1.hap2 | Chromosome | 29.04.25 | Bat1K Project | 60386740 | 164085409 |
| HLarvNil1 | Arvicanthis niloticus | African grass rat | | 61156 | Mammalia; Theria; Euth | GCA_011762505.1 | NCBI | mArvNil1.pat.X | Chromosome | 27.03.20 | Vertebrate Genomes Project | 11143170 | 82689117 |
| HLarvNilo2 | Arvicanthis niloticus | Nile rat | Mus niloticus,Africa | 61156 | Mammalia; Theria; Euth | GCF_011762505.2 | NCBI | mArvNil1.pat.X | Chromosome | 29.01.25 | Vertebrate Genomes Project | 11143170 | 82689117 |
| HLarvAmp1 | Arvicola amphibius | Eurasian water mole | 1758),Arvicola terre | 1047088 | Mammalia; Theria; Euth | GCA_903992535.1 | NCBI | mArvAmp1.1 | Chromosome | 06.08.20 | SC | 5392280 | 138658583 |

### Supplementary Table 7: Mammalian genomes aligned to the human, mouse, rat, naked mole rat, and Masai giraffe T2T assemblies.

Reference species are in bold.

| Assembly name | Species | Common name | Other species names | Species Taxonomy ID | Taxonomic Lineage | NCBI accession | Source of assembly | NCBI assembly name | NCBI assembly status | Submission date | Submitter organization | contig N50 (bp) | scaffold N50 (bp) |
|---|---|---|---|---|---|---|---|---|---|---|---|---|---|
| HLaseSto2 | Aselliscus stoliczkanus | Stoliczkas trident bat | Stoliczka's Asian tr | 188568 | Mammalia; Theria; Euth | GCA_043727835.1 | NCBI, Bat1K | | | 02.10.21 | | 64984936 | 162130651 |
| HLaseSto4 | Aselliscus stoliczkanus | Stoliczkas trident bat | Stoliczka's Asian tr | 188568 | Mammalia; Theria; Euth | GCA_033961575.1 | NCBI | ASM3396157v1 | Chromosome | 28.11.23 | East China Normal Universit | 73009000 | 162004500 |
| HLateBel1 | Ateles belzebuth | White-bellied spider monkey | long-haired spider | 9507 | Mammalia; Theria; Euth | GCA_963573605.1 | NCBI | PGDP_AteBel | Scaffold | 31.10.23 | IBE(CSIC-UNIVERSITAT PO | 51917 | 51919 |
| HLateBelz2 | Ateles belzebuth | White-bellied spider monkey | long-haired spider | 9507 | Mammalia; Theria; Euth | GCA_057808415.1 | NCBI | USFQ_Abelze_01 | Contig | 01.06.26 | Universidad San Francisco d | 12780818 | 12780818 |
| HLateCha1 | Ateles chamek | Black spider monkey | Ateles paniscus cha | 118643 | Mammalia; Theria; Euth | GCA_963574935.1 | NCBI | PGDP_AteCha | Scaffold | 31.10.23 | IBE(CSIC-UNIVERSITAT PO | 51908 | 51921 |
| HLateFus1 | Ateles fusciceps | Brown-headed spider monkey | Ateles geoffroyi fus | 9508 | Mammalia; Theria; Euth | GCA_036589455.2 | NCBI | USFQ_Afusci_2 | Scaffold | 17.12.24 | Universidad San Francisco d | 7542955 | 7560531 |
| HLateGeo1 | Ateles geoffroyi | black-handed spider monkey | Central American s | 9509 | Mammalia; Theria; Euth | GCA_004024785.1 | NCBI | AteGeo_v1_BIUU | Scaffold | 15.01.19 | Broad Institute | 59033 | 73111 |
| HLateGeo2 | Ateles geoffroyi | black-handed spider monkey | Central American s | 9509 | Mammalia; Theria; Euth | GCA_023783555.1 | NCBI | ASM2378355v1 | Contig | 17.06.22 | BGI-Shenzhen | 29212752 | 29212752 |
| HLateHyb1 | Ateles hybridus | brown spider monkey | Ateles belzebuth hy | 129801 | Mammalia; Theria; Euth | GCA_916098195.1 | NCBI | ORGONE_01 | Scaffold | 22.09.21 | IBE (Institut de Biologia Evo | 50515269 | 50515269 |
| HLateMar1 | Ateles marginatus | White-cheeked spider monkey | | 1529884 | Mammalia; Theria; Euth | GCA_963573555.1 | NCBI | PGDP_AteMar | Scaffold | 02.11.23 | IBE(CSIC-UNIVERSITAT PO | 53900 | 53900 |
| HLatePan1 | Ateles paniscus | Red-faced black spider monkey | Simia paniscus | 9510 | Mammalia; Theria; Euth | GCA_963573985.1 | NCBI | PGDP_AtePan | Scaffold | 31.10.23 | IBE(CSIC-UNIVERSITAT PO | 58585 | 58589 |
| HLaxiPor1 | Axis porcinus | Hog deer | Cervus porcinus | 57737 | Mammalia; Theria; Euth | GCA_003798545.1 | NCBI | ASM379854v1 | Scaffold | 20.11.18 | Novogene Bioinformatics Te | 172761 | 20764858 |
| HLaxiPorc2A | Axis porcinus | Hog deer | Cervus porcinus | 57737 | Mammalia; Theria; Euth | GCA_054883215.1 | NCBI | mAxiPor1.hap1 | Chromosome | 30.01.26 | Vertebrate Genomes Project | 54160790 | 81775362 |
| HLbabCel1 | Babyrousa celebensis | North Sulawesi babirusa | Babyrousa babyrus | 1303000 | Mammalia; Theria; Euth | DNA Zoo Consortium | DNA Zoo Consortium | | | 05.08.22 | | 52115 | 112896847 |
| HLbabCele2A | Babyrousa celebensis | North Sulawesi babirusa | Babyrousa babyrus | 1303000 | Mammalia; Theria; Euth | GCA_057927545.1 | NCBI | mBabCel1.hap1 | Chromosome | 03.06.26 | Vertebrate Genomes Project | 12822494 | 137228431 |
| HLbalMys1 | Balaena mysticetus | bowhead whale | bowhead,Greenlan | 27602 | Mammalia; Theria; Euth | http://alfred.liv.ac.uk/dow | http://alfred.liv.ac.uk/downloads/bowhead_whale/bowhead_whale_ | | | 21.02.18 | | 33808 | 876686 |
| HLbalAcu2 | Balaenoptera acutorostrata | minke whale | lesser rorqual | 9767 | Mammalia; Theria; Euth | GCA_949987535.1 | NCBI | mBalAcu1.1 | Chromosome | 01.05.23 | WELLCOME SANGER INST | 3015723 | 116513105 |
| HLbalBon1 | Balaenoptera bonaerensis | Antarctic minke whale | | 33556 | Mammalia; Theria; Euth | GCA_000978805.1 | NCBI | ASM97880v1 | Scaffold | 18.03.15 | Division of Biological Scienc | 8410 | 20082 |
| HLbalBor1 | Balaenoptera borealis | Sei whale | | 9768 | Mammalia; Theria; Euth | GCA_965194725.1 | NCBI | mBalBor1.hap2.1 | Scaffold | 05.03.25 | WELLCOME SANGER INST | 2797172 | 105947969 |
| HLbalBore1A | Balaenoptera borealis | Sei whale | | 9768 | Mammalia; Theria; Euth | GCA_965194805.1 | NCBI | mBalBor1.hap1.1 | Chromosome | 10.03.25 | WELLCOME SANGER INST | 2585625 | 118917181 |
| HLbalEde1 | Balaenoptera edeni | pygmy Brydes whale | Balaenoptera eden | 9769 | Mammalia; Theria; Euth | DNA Zoo Consortium | DNA Zoo Consortium | | | 10.07.20 | | 70721 | 99560599 |
| HLbalEden2 | Balaenoptera edeni | Edens whale | pygmy Bryde's wha | 9769 | Mammalia; Theria; Euth | GCA_052818205.1 | NCBI | BalEdn.hic.v1 | Chromosome | 24.09.25 | Hong Kong Baptist Universit | 56810546 | 112310848 |
| HLbalMus2 | Balaenoptera musculus | Blue whale | | 9771 | Mammalia; Theria; Euth | GCF_009873245.2 | NCBI | mBalMus1.pri.v3 | Chromosome | 02.10.20 | G10K | 6315640 | 110314666 |
| HLbalPhy2 | Balaenoptera physalus | Fin whale | finback whale,com | 9770 | Mammalia; Theria; Euth | DNA Zoo Consortium | DNA Zoo Consortium | | | 03.05.22 | | 38471 | 77706511 |
| HLbalPhy3 | Balaenoptera physalus | Fin whale | common rorqual,fin | 9770 | Mammalia; Theria; Euth | GCA_023338255.1 | NCBI | SBiKF_Bphy_ph2 | Scaffold | 11.05.22 | Senckenberg BiK-F | 146061 | 24939677 |
| HLbalPhy4 | Balaenoptera physalus | Fin whale | Balaena physalus,c | 9770 | Mammalia; Theria; Euth | GCA_965194765.1 | NCBI | mBalPhy2.hap2.1 | Scaffold | 05.03.25 | WELLCOME SANGER INST | 2312464 | 106919552 |
| HLbalPhys5A | Balaenoptera physalus | Fin whale | finback whale,com | 9770 | Mammalia; Theria; Euth | GCA_965194825.1 | NCBI | mBalPhy2.hap1.1 | Chromosome | 10.03.25 | WELLCOME SANGER INST | 2079521 | 110866263 |
| HLbalRic1 | Balaenoptera ricei | Rices whale | Balaenoptera eden | 2746895 | Mammalia; Theria; Euth | DNA Zoo Consortium | DNA Zoo Consortium | | | 06.07.22 | | 70721 | 99560599 |
| HLbalRic2 | Balaenoptera ricei | Rices whale | Balaenoptera eden | 2746895 | Mammalia; Theria; Euth | GCF_028023285.1 | NCBI | mBalRic1.hap2 | Chromosome | 30.01.23 | Vertebrate Genomes Project | 36541936 | 122071569 |
| HLbarLeu1 | Barbastella leucomelas | Eastern barbastelle | Vespertilio leucome | 187009 | Mammalia; Theria; Euth | Sciencedb https://doi.org | Sciencedb https://doi.org/10.57760/sciencedb.11285 | | | 25.12.24 | | 48556 | 11789137 |
| HLbasNebl1 | Bassaricyon neblina | Olinguito | | 1386914 | Mammalia; Theria; Euth | GCA_056902615.1 | NCBI | ASM5690261v1 | Scaffold | 26.04.26 | Iridian Genomes | 9263 | 141080946 |
| HLbasAst1 | Bassariscus astutus | ringtail | | 55047 | Mammalia; Theria; Euth | DNA Zoo Consortium | DNA Zoo Consortium | | | 11.04.21 | | 39652 | 101529512 |
| HLbasSum1 | Bassariscus sumichrasti | Cacomistle | | 392507 | Mammalia; Theria; Euth | DNA Zoo Consortium | DNA Zoo Consortium | | | 01.08.20 | | 44551 | 125116104 |
| HLbatSui1 | Bathyergus suillus | Cape dune mole-rat | Mus suillus,Cape d | 10172 | Mammalia; Theria; Euth | DNA Zoo Consortium | DNA Zoo Consortium | | | 13.10.24 | | 36799 | 60714869 |
| HLbatSuil2 | Bathyergus suillus | Cape dune mole-rat | Mus suillus,Cape d | 10172 | Mammalia; Theria; Euth | GCA_988425685.1 | NCBI | mBatSui1.1.pri | Contig | 21.10.26 | Transylvanian Institute of Ne | 53786114 | 53786114 |
| HLbeaHun1 | Beatragus hunteri | Hirola | | 59527 | Mammalia; Theria; Euth | GCA_004027495.1 | NCBI | BeaHun_v1_BIUU | Scaffold | 16.01.19 | Broad Institute | 57444 | 69303 |
| HLbetGaim1A | Bettongia gaimardi | Tasmanian bettong | Kangurus gaimardi | 223568 | Mammalia; Theria; Meta | GCA_050230965.1 | NCBI | bettong.v1.2.hap1 | Scaffold | 07.05.25 | The University of Sydney | 87363 | 2927997 |
| HLbetPenOgi1 | Bettongia penicillata ogilbyi | woylie | brush-tailed bettong | 881300 | Mammalia; Theria; Meta | GCA_023548195.1 | NCBI | mBetpen1.pri.20210916 | Scaffold | 25.05.22 | The University of Sydney | 1995330 | 6939976 |
| HLbisBisBis2 | Bison bison bison | American bison | Bos (Bison) bison,B | 43346 | Mammalia; Theria; Euth | DNA Zoo Consortium | DNA Zoo Consortium | | | 19.02.21 | | 18165 | 101686351 |
| HLbisBon1 | Bison bonasus | European bison | Bison bison bonasu | 9902 | Mammalia; Theria; Euth | GCA_963879515.1 | NCBI | ETH_BisBon1 | Scaffold | 17.12.23 | ETH ZURICH | 91242619 | 104743180 |
| HLblaBrev1 | Blarina brevicauda | Short-tailed shrew | northern short-taile | 9387 | Mammalia; Theria; Euth | GCA_051295465.1 | NCBI | mBlaBre1_p1.1 | Contig | 11.07.25 | Canada's national platform f | 2920142 | 2920142 |
| HLblaBrev2A | Blarina brevicauda | Short-tailed shrew | Sorex brevicaudus, | 9387 | Mammalia; Theria; Euth | GCA_061613695.1 | NCBI | mBlaBre2.hap1 | Chromosome | 24.09.26 | Vertebrate Genomes Project | 6698020 | 103908460 |
| HLbosFro1 | Bos frontalis | gayal | mithun,Bos gaurus | 30520 | Mammalia; Theria; Euth | GCA_007844835.1 | NCBI | NRC_Mithun_1 | Scaffold | 05.08.19 | NRC on Mithun ICAR | 28709 | 1003348 |
| HLbosGau1 | Bos gaurus | gaur | seladang | 9904 | Mammalia; Theria; Euth | GCA_014182915.1 | NCBI | ARS_UOA_Gaur_1 | Chromosome | 13.08.20 | USDA, ARS, USMARC | 13340585 | 104471907 |
| HLbosGru1 | Bos grunniens | domestic yak | Bos mutus grunnie | 30521 | Mammalia; Theria; Euth | GCA_005887515.2 | NCBI | BosGru3.0 | Chromosome | 10.06.19 | Lanzhou University | 44716738 | 114386978 |
| HLbosGrun2 | Bos grunniens | Domestic yak | yak,Bos mutus grun | 30521 | Mammalia; Theria; Euth | GCA_055505025.1 | NCBI | Bosgru_T2T1.0 | Chromosome | 24.02.26 | Chinese Academy of Agricul | 93513064 | 105134596 |
| HLbosInd2 | Bos indicus | zebu cattle | zebu,Bos primigeni | 9915 | Mammalia; Theria; Euth | GCA_002933975.1 | NCBI | ASM293397v1 | Chromosome | 22.02.18 | Anand Agricultural University | 64498 | 104295553 |
| HLbosIndi3 | Bos indicus | Zebu cattle | Bos primigenius inc | 9915 | Mammalia; Theria; Euth | GCF_029378745.1 | NCBI | NIAB-ARS_B.indTharparkar_ | Chromosome | 24.03.23 | USDA ARS, NIAB | 42080189 | 104596815 |
| HLbosIndiX1 | Bos indicus x Bos taurus | Hybrid cattle | hybrid cow,Bos prin | 30522 | Mammalia; Theria; Euth | GCF_003369695.1 | NCBI | UOA_Brahman_1 | Chromosome | 30.11.18 | University of Adelaide | 26764281 | 104466507 |
| HLbosJav1 | Bos javanicus | banteng | wild banteng,Bos b | 9906 | Mammalia; Theria; Euth | GCF_032452875.1 | NCBI | ARS-OSU_banteng_1.0 | Chromosome | 11.10.23 | Ruminant T2T Consortium | 47146240 | 87549292 |
| HLbosMut2 | Bos mutus | wild yak | Poephagus mutus, | 72004 | Mammalia; Theria; Euth | GCA_007646595.3 | NCBI | ASM764659v3 | Scaffold | 21.10.19 | Lanzhou University | 90625 | 16589160 |
| HLbosTau10 | Bos taurus | cattle | domestic cow,bovin | 9913 | Mammalia; Theria; Euth | GCF_002263795.3 | NCBI | ARS-UCD2.0 | Chromosome | 01.07.23 | USDA ARS | 26402946 | 103308737 |
| bosTau9 | Bos taurus | cattle | dairy cow,Bos bovis | 9913 | Mammalia; Theria; Euth | GCF_002263795.1 | NCBI | ARS-UCD1.2 | Chromosome | 11.04.18 | USDA ARS | 25896116 | 103308737 |
| HLbraCav1A | Brachyphylla cavernarum | Antillean fruit-eating bat | | 9421 | Mammalia; Theria; Euth | GCA_987486965.1 | NCBI, Bat1K 21 Families project | | | 30.10.23 | | 74123662 | 170914627 |
| HLbraCav1B | Brachyphylla cavernarum | Antillean fruit-eating bat | | 9421 | Mammalia; Theria; Euth | GCA_988281915.1 | Bat1K 21 Families project; Morales et al. Nature 2026 | | | 30.10.23 | | 93063898 | 180023428 |
| HLbraAra1 | Brachyteles arachnoides | Woolly spider monkey | Simia arachnoides, | 30594 | Mammalia; Theria; Euth | GCA_047496155.1 | NCBI | ASM4749615v1 | Contig | 07.02.25 | Kent State University | 58885235 | 58885235 |
| HLbraHypo1 | Brachyteles hypoxanthus | Northern muriqui | Simia hypoxantha,B | 342807 | Mammalia; Theria; Euth | GCA_049997475.1 | NCBI | UFG_Bhy_1.0 | Scaffold | 29.04.25 | Primate Conservation Seque | 16955 | 29133 |
| HLbraTor4 | Bradypus torquatus | Maned three-toed sloth | | 227087 | Mammalia; Theria; Euth | GCA_963992745.1 | NCBI, CollOmic | | | 26.11.23 | | 4748776 | 156600181 |
| HLellLut1 | Bramus lutescens | Transcaucasian mole vole | Ellobius lutescens | 39086 | Mammalia; Theria; Euth | GCA_001685075.1 | NCBI | ASM168507v1 | Scaffold | 14.07.16 | Erasmus medical center (Era | 11648 | 242123 |

### Supplementary Table 7: Mammalian genomes aligned to the human, mouse, rat, naked mole rat, and Masai giraffe T2T assemblies.

Reference species are in bold.

| Assembly name | Species | Common name | Other species names | Species Taxonomy ID | Taxonomic Lineage | NCBI accession | Source of assembly | NCBI assembly name | NCBI assembly status | Submission date | Submitter organization | contig N50 (bp) | scaffold N50 (bp) |
|---|---|---|---|---|---|---|---|---|---|---|---|---|---|
| HLbubBub2 | Bubalus bubalis | water buffalo | Bubalus arnee bub | 89462 | Mammalia; Theria; Euth | GCA_003121395.1 | NCBI | UOA_WB_1 | Chromosome | 14.05.18 | University of Adelaide | 22441509 | 117219835 |
| HLbubDep1 | Bubalus depressicornis | lowland anoa | Bubalus depressicc | 27596 | Mammalia; Theria; Euth | GCA_025584935.1 | NCBI | MNHNYannick_LA_1 | Scaffold | 05.10.22 | Museum national d'Histoire r | 34173 | 37876 |
| HLbubKer1 | Bubalus kerabau | carabao | Bubalus bubalis ca | 3119969 | Mammalia; Theria; Euth | GCF_029407905.1 | NCBI | PCC_UOA_SB_1v2 | Chromosome | 31.03.23 | University of Adelaide | 91172394 | 121846921 |
| HLbudTax1 | Budorcas taxicolor | takin | | 37181 | Mammalia; Theria; Euth | GCA_023091745.1 | NCBI | Takin1.0 | Chromosome | 22.04.22 | Northwest A&F University | 64431831 | 101265939 |
| HLcacAyr1 | Cacajao ayresi | Primates | Cacajao sp. IPF-20 | 535896 | Mammalia; Theria; Euth | GCA_963573425.1 | NCBI | PGDP_CacAyr | Scaffold | 31.10.23 | IBE(CSIC-UNIVERSITAT PO | 76643 | 76643 |
| HLcacCal1 | Cacajao calvus | Bald Uacari | Simia calva,red uak | 30596 | Mammalia; Theria; Euth | GCA_963573955.1 | NCBI | PGDP_CacCal | Scaffold | 31.10.23 | IBE(CSIC-UNIVERSITAT PO | 68772 | 68795 |
| HLcacHos1 | Cacajao hosomi | Primates | Cacajao sp. IPF-20 | 535897 | Mammalia; Theria; Euth | GCA_963573795.1 | NCBI | PGDP_CacHos | Scaffold | 31.10.23 | IBE(CSIC-UNIVERSITAT PO | 71453 | 71457 |
| HLcacMel1 | Cacajao melanocephalus | Black-headed Uacari | black uakari,Cacaja | 70825 | Mammalia; Theria; Euth | GCA_963573385.1 | NCBI | PGDP_CacMel | Scaffold | 01.11.23 | IBE(CSIC-UNIVERSITAT PO | 71276 | 71282 |
| HLcalGoe1 | Callimico goeldii | Goeldis marmoset | Goeldi's monkey,M | 9495 | Mammalia; Theria; Euth | DNA Zoo Consortium | DNA Zoo Consortium | | | 11.07.22 | | 46120 | 111553634 |
| HLcalJac5 | Callithrix jacchus | white-tufted-ear marmoset | Callithrix jacchus ja | 9483 | Mammalia; Theria; Euth | GCF_011100555.1 | NCBI | mCalJa1.2.pat.X | Chromosome | 28.04.21 | Vertebrate Genomes Project | 13222669 | 136971485 |
| HLcalJacc6 | Callithrix jacchus | White-tufted-ear marmoset | white ear-tufted ma | 9483 | Mammalia; Theria; Euth | GCA_049354715.1 | NCBI | calJac240_pri | Chromosome | 08.04.25 | University of California Santa | 137132494 | 141933726 |
| calJac4 | Callithrix jacchus | white-tufted-ear marmoset | Callithrix jacchus ja | 9483 | Mammalia; Theria; Euth | GCF_009663435.1 | NCBI | Callithrix_jacchus_cj1700_1. | Chromosome | 22.05.20 | McDonnell Genome Institute | 25227091 | 98198953 |
| HLcalPen1 | Callithrix penicillata | Black-pencilled marmoset | Simia penicillata,bla | 57378 | Mammalia; Theria; Euth | GCA_046862485.1 | NCBI | Cpen_1.0 | Chromosome | 22.01.25 | Arizona State University | 32659 | 124262003 |
| HLcalUrs1 | Callorhinus ursinus | northern fur seal | Callorhynus ursius | 34884 | Mammalia; Theria; Euth | GCA_003265705.1 | NCBI | ASM326570v1 | Scaffold | 26.06.18 | Canada's Genomics Enterpr | 133024 | 31506801 |
| HLcalLat1A | Callospermophilus lateralis | Golden-mantled ground squirrel | Tamias lateralis,Sp | 76772 | Mammalia; Theria; Euth | GCA_048772815.1 | NCBI | mCalLat2.hap1 | Chromosome | 21.03.25 | Vertebrate Genomes Project | 6579271 | 94176142 |
| HLcalLat1B | Callospermophilus lateralis | Golden-mantled ground squirrel | Spermophilus latera | 76772 | Mammalia; Theria; Euth | GCA_048772825.1 | NCBI | mCalLat2.hap2 | Chromosome | 21.03.25 | Vertebrate Genomes Project | 13623428 | 114988597 |
| HLcamBac1 | Camelus bactrianus | Bactrian camel | camel,two-humped | 9837 | Mammalia; Theria; Euth | GCA_000767855.1 | NCBI | Ca_bactrianus_MBC_1.0 | Scaffold | 23.10.14 | Inner Mongolia Agricultural U | 139019 | 8812066 |
| HLcamDro2 | Camelus dromedarius | Arabian camel | dromedary camel,o | 9838 | Mammalia; Theria; Euth | GCA_000803125.3 | NCBI | CamDro3 | Chromosome | 07.10.19 | Vetmeduni Vienna | 236391 | 70369702 |
| HLcamDro3A | Camelus dromedarius | Arabian camel | dromedary,dromed | 9838 | Mammalia; Theria; Euth | GCF_036321535.1 | NCBI | mCamDro1.pat | Chromosome | 31.01.24 | Vertebrate Genomes Project | 31216184 | 72991593 |
| HLcamDro3B | Camelus dromedarius | Arabian camel | one-humped came | 9838 | Mammalia; Theria; Euth | GCA_036321565.1 | NCBI | mCamDro1.hap2 | Chromosome | 31.01.24 | Vertebrate Genomes Project | 28900355 | 70331411 |
| HLcamFer3 | Camelus ferus | Wild Bactrian camel | Camelus bactrianus | 419612 | Mammalia; Theria; Euth | GCA_009834535.1 | NCBI | BCGSAC_Cfer_1.0 | Chromosome | 08.01.20 | The Bactrian Camels Genom | 5365398 | 76025729 |
| HLcanAure1 | Canis aureus | Golden jackal | | 68724 | Mammalia; Theria; Euth | GCF_053574225.1 | NCBI | VMU_Caureus_v.1.0 | Chromosome | 21.11.25 | University of Veterinary Med | 56644425 | 68033816 |
| HLcanLat1 | Canis latrans | Coyote | | 9614 | Mammalia; Theria; Euth | GCA_034620425.1 | NCBI | Cla-1 | Chromosome | 27.12.23 | Texas A&M University | 42015997 | 64494502 |
| HLcanLup8 | Canis lupus | Gray wolf | grey wolf | 9612 | Mammalia; Theria; Euth | GCA_905319855.2 | NCBI | mCanLor1.2 | Chromosome | 26.03.21 | WELLCOME SANGER INST | 34375412 | 65778685 |
| HLcanLupBai8A | Canis lupus baileyi | Mexican gray wolf | grey wolf,Canis nub | 143281 | Mammalia; Theria; Euth | GCF_048164855.1 | NCBI | mCanLup2.hap1 | Chromosome | 27.02.25 | Vertebrate Genomes Project | 31962680 | 65569260 |
| HLcanLupDin2 | Canis lupus dingo | dingo | Canis dingo,gray w | 286419 | Mammalia; Theria; Euth | DNA Zoo Consortium | DNA Zoo Consortium | | | 14.07.22 | | 5374581 | 63865217 |
| HLcanLupFam7 | Canis lupus familiaris | Dog | grey wolf,Canis lup | 9615 | Mammalia; Theria; Euth | GCF_014441545.1 | NCBI | ROS_Cfam_1.0 | Chromosome | 03.09.20 | The Roslin Institute | 12024593 | 64037277 |
| canFam3 | Canis lupus familiaris | dog | Canis familiaris,gre | 9615 | Mammalia; Theria; Euth | GCF_000002285.3 | NCBI | CanFam3.1 | Chromosome | 02.11.11 | Dog Genome Sequencing C | 267478 | 45876610 |
| canFam4 | Canis lupus familiaris | dog | Canis canis,gray w | 9615 | Mammalia; Theria; Euth | GCA_011100685.1 | NCBI | UU_Cfam_GSD_1.0 | Chromosome | 10.03.20 | Uppsala University | 14840767 | 64299765 |
| canFam5 | Canis lupus familiaris | dog | beagle dogs,Canis | 9615 | Mammalia; Theria; Euth | GCA_005444595.1 | NCBI | UMICH_Zoey_3.1 | Chromosome | 30.05.19 | University of Michigan | 4722218 | 64204256 |
| canFam6 | Canis lupus familiaris | dog | beagle dog,grey wo | 9615 | Mammalia; Theria; Euth | GCF_000002285.5 | UCSC | | | 14.01.22 | | 26759743 | 63738581 |
| HLcapMar3 | Caperea marginata | Pygmy right whale | Balaena marginata | 27604 | Mammalia; Theria; Euth | GCA_029224305.1 | NCBI | Cmar_C18_SBIK-F_TBG_1 | Scaffold | 16.03.23 | Senckenberg BiK-F, LOEWE | 19492 | 112264 |
| HLcapAeg1 | Capra aegagrus | wild goat | Capra hircus aegag | 9923 | Mammalia; Theria; Euth | GCA_000765075.1 | NCBI | Caeg1 | Scaffold | 15.07.14 | EBI | 51868 | 1750063 |
| HLcapHir2 | Capra hircus | goat | goats,Naine d'Afriq | 9925 | Mammalia; Theria; Euth | GCA_001704415.1 | NCBI | ARS1 | Chromosome | 24.08.16 | USDA ARS | 26244591 | 87277232 |
| HLcapHirc3 | Capra hircus | Goat | Capra aegagrus hir | 9925 | Mammalia; Theria; Euth | GCA_041735815.1 | NCBI | T2T-goat2.0 | Complete Genome | 04.09.24 | China Agricultural University | 100793790 | 100793790 |
| HLcapIbe1 | Capra ibex | Alpine ibex | ibex | 72542 | Mammalia; Theria; Euth | GCA_006410555.1 | NCBI | IBX | Scaffold | 24.06.19 | Northwestern Polytechnical | 380983 | 61905114 |
| HLcapIbex2 | Capra ibex | Alpine ibex | ibex | 72542 | Mammalia; Theria; Euth | GCA_054642885.1 | NCBI | CapIbe1.0 | Chromosome | 07.01.26 | Istituto Italiano di Tecnologia | 58703036 | 101249638 |
| HLcapNubi1A | Capra nubiana | Nubian ibex | Capra ibex nubiana | 72543 | Mammalia; Theria; Euth | GCA_054855995.1 | NCBI | mCapNub1.hap1 | Chromosome | 30.01.26 | Vertebrate Genomes Project | 91324156 | 95383454 |
| HLcapSib1 | Capra sibirica | Siberian ibex | Capra ibex sibericu | 72544 | Mammalia; Theria; Euth | GCA_003182615.2 | NCBI | ASM318261v2 | Scaffold | 30.10.18 | Northwest A&F University | 376582 | 15190720 |
| HLcapCap1 | Capreolus capreolus | Western roe deer | Cervus capreolus | 9858 | Mammalia; Theria; Euth | GCA_951849835.1 | NCBI | ETH_CapCap1 | Contig | 15.07.23 | ETH ZURICH | 69851389 | 69851389 |
| HLcapPyg1 | Capreolus pygargus | Eastern roe deer | Capreolus capreolu | 48560 | Mammalia; Theria; Euth | GCA_012922965.1 | NCBI | ASM1292296v1 | Scaffold | 28.04.20 | Northwestern Polytechnical | 80310 | 6067221 |
| HLcapSum1 | Capricornis sumatraensis | Sumatran serow | Naemorhedus sum | 34865 | Mammalia; Theria; Euth | GCF_032405125.1 | NCBI | serow.2 | Chromosome | 13.03.24 | Northwest A&F University | 100934918 | 112748084 |
| HLcarCaa1 | Caracal caracal | caracal | Felis caracal,Profel | 61394 | Mammalia; Theria; Euth | GCA_016801355.1 | NCBI | CarCar1.0 | Scaffold | 02.02.21 | Felidae consortium | 32916 | 2085423 |
| tarSyr2 | Carlito syrichta | Philippine tarsier | Tarsius syrichta | 1868482 | Mammalia; Theria; Euth | GCF_000164805.1 | NCBI | Tarsius_syrichta-2.0.1 | Scaffold | 18.09.13 | Washington University (Was | 38165 | 401181 |
| HLcarSyriFra3A | Carlito syrichta fraterculus | Bohol tarsier | Philippine tarsier,Ta | 3735306 | Mammalia; Theria; Euth | GCA_059932695.1 | NCBI | mCarSyr1.hap1 | Chromosome | 07.08.26 | Vertebrate Genomes Project | 10401877 | 86712982 |
| HLcarPer2 | Carollia perspicillata | Sebas short-tailed bat | | 40233 | Mammalia; Theria; Euth | GCA_056371365.1 | Hillerlab | | | 20.09.20 | | 31697900 | 240439855 |
| HLcarPer3 | Carollia perspicillata | Sebas short-tailed bat | | 40233 | Mammalia; Theria; Euth | GCA_004027735.1 | NCBI | CarPer_v1_BIUU | Scaffold | 16.01.19 | Broad Institute | 10341 | 10739 |
| HLcarSowe1A | Carollia sowelli | Sowells short-tailed bat | | 208969 | Mammalia; Theria; Euth | GCA_051307085.1 | NCBI | mCarSow1.hap1 | Chromosome | 14.07.25 | Bat1K Project | 63517445 | 330360365 |
| HLcarSowe1B | Carollia sowelli | Sowells short-tailed bat | | 208969 | Mammalia; Theria; Euth | GCA_051307135.1 | NCBI | mCarSow1.hap2 | Chromosome | 14.07.25 | Bat1K Project | 96807652 | 320412339 |
| HLcasCan3 | Castor canadensis | American beaver | | 51338 | Mammalia; Theria; Euth | DNA Zoo Consortium | DNA Zoo Consortium | | | 09.07.20 | | 266367 | 136673807 |
| HLcasCana4A | Castor canadensis | American beaver | | 51338 | Mammalia; Theria; Euth | GCA_047511655.2 | NCBI | mCasCan1.hap1v2 | Chromosome | 10.02.25 | Vertebrate Genomes Project | 59379167 | 158968201 |
| HLcasCana5 | Castor canadensis | American beaver | | 51338 | Mammalia; Theria; Euth | GCA_001984765.2 | NCBI | ASM198476v2 | Chromosome | 29.01.26 | Hospital for Sick Children | 144908913 | 158004004 |
| HLcasFibe1 | Castor fiber | Eurasian beaver | | 10185 | Mammalia; Theria; Euth | GCA_977036005.1 | NCBI | mCasFib1.1 | Chromosome | 13.11.25 | WELLCOME SANGER INST | 48519000 | 144294294 |
| HLcatWag1 | Catagonus wagneri | Chacoan peccary | | 51154 | Mammalia; Theria; Euth | GCA_004024745.2 | NCBI | CatWag_v2_BIUU_UCD | Scaffold | 15.07.19 | Broad Institute | 65965 | 19204659 |
| cavApe1 | Cavia aperea | Brazilian guinea pig | | 37548 | Mammalia; Theria; Euth | GCA_000688575.1 | NCBI | CavAp1.0 | Scaffold | 21.01.14 | Leibniz Institute for Zoo and | 1039 | 27928671 |
| HLcavPor4 | Cavia porcellus | domestic guinea pig | Mus porcellus,Cavi | 10141 | Mammalia; Theria; Euth | GCA_034190915.1 | NCBI | mCavPor4.1 | Scaffold | 07.12.23 | University of Maryland | 48931253 | 75707104 |
| HLcavTsc1 | Cavia tschudii | Montane guinea pig | | 143287 | Mammalia; Theria; Euth | GCA_004027695.1 | NCBI | CavTsc_v1_BIUU | Scaffold | 16.01.19 | Broad Institute | 64807 | 91436 |
| HLcalPym1 | Cebuella pygmaea | pygmy marmoset | Callithrix pygmaea | 9493 | Mammalia; Theria; Euth | DNA Zoo Consortium | DNA Zoo Consortium | | | 03.09.20 | | 56835 | 118608034 |
| HLcebAlb2 | Cebus albifrons | white-fronted capuchin | brown pale-fronted | 9514 | Mammalia; Theria; Euth | GCA_023783575.1 | NCBI | ASM2378357v1 | Contig | 17.06.22 | BGI-Shenzhen | 18502463 | 18502463 |

### Supplementary Table 7: Mammalian genomes aligned to the human, mouse, rat, naked mole rat, and Masai giraffe T2T assemblies.

Reference species are in bold.

| Assembly name | Species | Common name | Other species names | Species Taxonomy ID | Taxonomic Lineage | NCBI accession | Source of assembly | NCBI assembly name | NCBI assembly status | Submission date | Submitter organization | contig N50 (bp) | scaffold N50 (bp) |
|---|---|---|---|---|---|---|---|---|---|---|---|---|---|
| cebCap1 | Cebus imitator | white-faced sapajou | Cebus capucinus i | 1737458 | Mammalia; Theria; Euth | GCF_001604975.1 | NCBI | Cebus_imitator-1.0 | Scaffold | 04.04.16 | McDonnell Genome Institute | 41196 | 5274112 |
| HLcenSen1A | Centurio senex | Wrinkle-faced bat | | 27644 | Mammalia; Theria; Euth | GCA_058972505.1 | Bat1K 21 Families project; Morales et al. Nature 2026 | | | 21.08.24 | | 44369972 | 152395564 |
| HLcepBan1 | Cephalopachus bancanus | Horsfields tarsier | Tarsius bancanus,W | 9477 | Mammalia; Theria; Euth | GCA_027257055.1 | NCBI | ASM2725705v1 | Contig | 23.12.22 | BGI | 5252243 | 5252243 |
| HLcepZebr1A | Cephalophula zebra | Zebra duiker | Cephalophus zebra | 129233 | Mammalia; Theria; Euth | GCA_054099735.1 | NCBI | mCepZeb1.hap1 | Chromosome | 18.12.25 | Vertebrate Genomes Project | 65811789 | 117253595 |
| HLcepHar1 | Cephalophus harveyi | Harveys duiker | | 129224 | Mammalia; Theria; Euth | GCA_006410635.1 | NCBI | HVD | Scaffold | 24.06.19 | Northwestern Polytechnical | 61368 | 365466 |
| HLcepCom1 | Cephalorhynchus commersoni | Commersons dolphin | Cephalorhynchus c | 103582 | Mammalia; Theria; Euth | DNA Zoo Consortium | DNA Zoo Consortium | | | 19.02.21 | | 91726 | 104003720 |
| HLcerSimCot2 | Ceratotherium simum cottoni | northern white rhinoceros | square-lipped rhino | 310713 | Mammalia; Theria; Euth | GCA_021442165.1 | NCBI | ASM2144216v1 | Chromosome | 12.01.22 | Max Planck Institute for Mole | 16022912 | 65935509 |
| HLcerSimuSim3 | Ceratotherium simum simum | Southern white rhinoceros | Rhinoceros simus,w | 73337 | Mammalia; Theria; Euth | GCA_023653735.1 | NCBI | ASM2365373v1 | Chromosome | 29.06.22 | Northwest A&F University | 50391373 | 67555069 |
| cerAty1 | Cercocebus atys | sooty mangabey | Cercocebus torqua | 9531 | Mammalia; Theria; Euth | GCF_000955945.1 | NCBI | Caty_1.0 | Scaffold | 19.03.15 | Human Genome Sequencing | 112942 | 12849131 |
| HLcerAlb1 | Cercopithecus albogularis | Sykes monkey | Cercopithecus mitis | 867370 | Mammalia; Theria; Euth | GCA_023783535.1 | NCBI | ASM2378353v1 | Contig | 17.06.22 | BGI-Shenzhen | 13914891 | 13914891 |
| HLcerMit1 | Cercopithecus mitis | blue monkey | | 36225 | Mammalia; Theria; Euth | DNA Zoo Consortium | DNA Zoo Consortium | | | 30.05.22 | | 27912 | 51119100 |
| HLcerMon1 | Cercopithecus mona | Mona monkey | | 36226 | Mammalia; Theria; Euth | GCA_014849445.1 | NCBI | KIZ_CMon_1.0 | Scaffold | 05.10.20 | Kunming Institute of Zoology | 22791723 | 22791723 |
| HLcerNeg1 | Cercopithecus neglectus | De Brazzas monkey | | 36227 | Mammalia; Theria; Euth | GCA_004027615.1 | NCBI | CertNeg_v1_BIUU | Scaffold | 16.01.19 | Broad Institute | 9789 | 10270 |
| HLcerNegl2 | Cercopithecus neglectus | De Brazzas monkey | | 36227 | Mammalia; Theria; Euth | GCA_963574685.1 | NCBI | PGDP_CerNeg | Scaffold | 02.11.23 | IBE(CSIC-UNIVERSITAT PO | 44010 | 44019 |
| HLprzAlb1 | Cervus albirostris | white-lipped deer | Przewalskium albiro | 1088058 | Mammalia; Theria; Euth | GCA_006408465.1 | NCBI | WLD | Scaffold | 24.06.19 | Northwestern Polytechnical | 39627 | 3769372 |
| HLprzAlb2 | Cervus albirostris | White-lipped deer | Przewalskium albiro | 1088058 | Mammalia; Theria; Euth | GCA_046563475.1 | NCBI | NWIPB_Pralbi_1.0 | Chromosome | 08.01.25 | Northwest Institute of Platea | 41342000 | 76185968 |
| HLcerCan1 | Cervus canadensis | elk,wapiti | | 1574408 | Mammalia; Theria; Euth | GCF_019320065.1 | NCBI | ASM1932006v1 | Chromosome | 26.07.21 | Iowa State University | 914577 | 77654944 |
| HLcerEla2 | Cervus elaphus | red deer | | 9860 | Mammalia; Theria; Euth | GCF_910594005.1 | NCBI | mCerEla1.1 | Chromosome | 07.07.21 | WELLCOME SANGER INST | 68741660 | 83473711 |
| HLcerElapHip3 | Cervus elaphus hippelaphus | Red deer | Cervus hippelaphus | 46360 | Mammalia; Theria; Euth | GCA_002197005.1 | NCBI | CerEla1.0 | Chromosome | 19.06.17 | National Agricultural Resear | 7944 | 107358006 |
| HLcerHanYar1 | Cervus hanglu yarkandensis | Yarkand deer | Cervus elaphus yar | 84702 | Mammalia; Theria; Euth | GCA_010411085.1 | NCBI | CEY_v1 | Chromosome | 12.02.20 | Institute of Special Wild Eco | 268660 | 77688133 |
| HLcerNip1 | Cervus nippon | Sika deer | | 9863 | Mammalia; Theria; Euth | GCA_040085125.1 | NCBI | ASM4008512v1 | Chromosome | 07.06.24 | Northeast Forestry Universit | 89550226 | 89550226 |
| HLcheMed1 | Cheirogaleus medius | Lesser dwarf lemur | fat-tailed dwarf lem | 9460 | Mammalia; Theria; Euth | GCA_008086735.1 | NCBI | ASM808673v1 | Scaffold | 26.08.19 | Duke University | 34905 | 48318266 |
| HLcheMedi3A | Cheirogaleus medius | Lesser dwarf lemur | fat-tailed dwarf lem | 9460 | Mammalia; Theria; Euth | GCA_060039405.1 | NCBI | CmedOstrich.hap1 | Contig | 12.08.26 | University of Minnesota | 83368496 | 83368496 |
| HLcheLuc1 | Cheracebus lucifer | Primates | | 2487712 | Mammalia; Theria; Euth | GCA_963573755.1 | NCBI | PGDP_CheLuc | Scaffold | 01.11.23 | IBE(CSIC-UNIVERSITAT PO | 46755 | 46755 |
| HLcheLug1 | Cheracebus lugens | Black titi | Simia lugens,Callic | 210166 | Mammalia; Theria; Euth | GCA_963574535.1 | NCBI | PGDP_CheLug | Scaffold | 01.11.23 | IBE(CSIC-UNIVERSITAT PO | 58812 | 58813 |
| HLcheReg1 | Cheracebus regulus | Jurua collared titi | | 1812110 | Mammalia; Theria; Euth | GCA_963574635.1 | NCBI | PGDP_CheReg | Scaffold | 01.11.23 | IBE(CSIC-UNIVERSITAT PO | 56688 | 56688 |
| HLcheTor1 | Cheracebus torquatus | Collared titi | Callitrix torquata,Ca | 30592 | Mammalia; Theria; Euth | GCA_963574645.1 | NCBI | PGDP_CheTor | Scaffold | 01.11.23 | IBE(CSIC-UNIVERSITAT PO | 49680 | 49680 |
| chiLan1 | Chinchilla lanigera | long-tailed chinchilla | Mus laniger,Chinch | 34839 | Mammalia; Theria; Euth | GCF_000276665.1 | NCBI | ChiLan1.0 | Scaffold | 28.08.12 | Broad Institute | 61105 | 21893125 |
| HLchiNiv1 | Chionomys nivalis | European snow vole | Arvicola nivalis,Mic | 269649 | Mammalia; Theria; Euth | GCF_950005125.1 | NCBI | mChiNiv1.1 | Chromosome | 01.05.23 | WELLCOME SANGER INST | 30960136 | 88844950 |
| HLchiIsr1 | Chiropotes israelita | Primates | | 280163 | Mammalia; Theria; Euth | GCA_963573965.1 | NCBI | PGDP_ChiIsr | Scaffold | 01.11.23 | IBE(CSIC-UNIVERSITAT PO | 61605 | 61606 |
| HLchiSag1 | Chiropotes sagulatus | Primates | Chiropotes chiropo | 3134011 | Mammalia; Theria; Euth | GCA_963574175.1 | NCBI | PGDP_ChiSag | Scaffold | 01.11.23 | IBE(CSIC-UNIVERSITAT PO | 53522 | 53527 |
| HLchlAet1 | Chlorocebus aethiops | grivet | African green monk | 9534 | Mammalia; Theria; Euth | GCA_023783515.1 | NCBI | ASM2378351v1 | Contig | 17.06.22 | BGI-Shenzhen | 9639656 | 9639656 |
| HLchlSab3 | Chlorocebus sabaeus | green monkey | Cercopithecus sabe | 60711 | Mammalia; Theria; Euth | GCF_015252025.1 | NCBI | Vero_WHO_p1.0 | Scaffold | 06.11.20 | Viral Vectors and Vaccines B | 839654 | 81790585 |
| HLchlSaba4A | Chlorocebus sabaeus | Green monkey | Chlorocebus aethio | 60711 | Mammalia; Theria; Euth | GCF_047675955.1 | NCBI | mChlSab1.0.hap1 | Chromosome | 12.02.25 | University of California Santa | 13913161 | 100816256 |
| HLchoMin1A | Choeroniscus minor | lesser long-tailed bat | Choeronycteris min | 249003 | Mammalia; Theria; Euth | GCA_985607375.1 | Bat1K 21 Families project; Morales et al. Nature 2026 | | | 01.11.23 | | 25879020 | 316056839 |
| HLchoMin1B | Choeroniscus minor | lesser long-tailed bat | Choeronycteris min | 249003 | Mammalia; Theria; Euth | GCA_988285625.1 | Bat1K 21 Families project; Morales et al. Nature 2026 | | | 01.11.23 | | 22144435 | 314084203 |
| HLchoDid2 | Choloepus didactylus | southern two-toed sloth | Choloepus brasilien | 27675 | Mammalia; Theria; Euth | GCF_015220235.1 | NCBI | mChoDid1.pri | Chromosome | 03.11.20 | Vertebrate Genomes Project | 20994632 | 146178362 |
| HLchoHof3 | Choloepus hoffmanni | Hoffmanns two-fingered sloth | Hoffmann's two-toe | 9358 | Mammalia; Theria; Euth | DNA Zoo Consortium | DNA Zoo Consortium | | | 10.07.20 | | 62424 | 140950122 |
| chrAsi1 | Chrysochloris asiatica | Cape golden mole | | 185453 | Mammalia; Theria; Euth | GCF_000296735.1 | NCBI | ChrAsi1.0 | Scaffold | 19.09.12 | Broad Institute | 19631 | 13470186 |
| HLchrBra1 | Chrysocyon brachyurus | maned wolf | | 68728 | Mammalia; Theria; Euth | DNA Zoo Consortium | DNA Zoo Consortium | | | 10.04.21 | | 90967 | 60785871 |
| HLcisSea1A | Cistugo seabrae | Angolan wing-gland bat | Myotis seabrai,Cist | 712048 | Mammalia; Theria; Euth | GCA_061228675.1 | NCBI | | | 13.09.26 | | 51902326 | 91370018 |
| HLcleRut1 | Clethrionomys rutilus | Northern red-backed vole | Mus rutilus,Myodes | 537920 | Mammalia; Theria; Euth | GCA_040207285.1 | NCBI | mMyoRut1_p1.0 | Contig | 17.06.24 | Canada's national platform f | 42196457 | 42196457 |
| HLeptNil3 | Cnephaeus nilssonii | Northern bat | Eptesicus nilssoni,V | 59451 | Mammalia; Theria; Euth | GCA_951640355.1 | NCBI | | | 03.07.24 | | 2474537 | 98018206 |
| HLcoePre1 | Coendou prehensilis | Brazilian porcupine | | 187985 | Mammalia; Theria; Euth | DNA Zoo Consortium | DNA Zoo Consortium | | | 30.08.20 | | 32321 | 42412415 |
| colAng1 | Colobus angolensis palliatus | Angolan colobus | Angola colobus | 336983 | Mammalia; Theria; Euth | GCF_000951035.1 | NCBI | Cang.pa_1.0 | Scaffold | 12.03.15 | Baylor College of Medicine | 38363 | 7840981 |
| HLcolGue1 | Colobus guereza | mantled guereza | eastern black-and - | 33548 | Mammalia; Theria; Euth | GCA_021498455.1 | NCBI | ASM2149845v1 | Chromosome | 19.01.22 | BGI-Shenzhen | 15612012 | 145964134 |
| HLcolGuer2 | Colobus guereza | Mantled guereza | Colobus abyssinicu | 33548 | Mammalia; Theria; Euth | GCA_030247045.1 | NCBI | ASM3024704v1 | Chromosome | 12.06.23 | BGI-Shenzhen | 15612012 | 149281349 |
| conCri1 | Condylura cristata | star-nosed mole | | 143302 | Mammalia; Theria; Euth | GCF_000260355.1 | NCBI | ConCri1.0 | Scaffold | 01.05.12 | Broad Institute | 46163 | 55520359 |
| HLconTau2 | Connochaetes taurinus | brindled gnu | white-bearded gnu, | 9927 | Mammalia; Theria; Euth | DNA Zoo Consortium | DNA Zoo Consortium | | | 31.07.20 | | 68346 | 98098359 |
| HLcorMex1 | Corynorhinus mexicanus | Mexican big-eared bat | Plecotus mexicanu | 712049 | Mammalia; Theria; Euth | GCA_985613265.1 | Bat1K 21 Families project; Morales et al. Nature 2026 | | | 09.02.24 | | 6443000 | 163033761 |
| HLcorRaf1 | Corynorhinus rafinesquii | Rafinesques big-eared bat | Plecotus rafinesqui | 27674 | Mammalia; Theria; Euth | DNA Zoo Consortium | DNA Zoo Consortium | | | 28.02.22 | | 35099 | 144810274 |
| HLcorTow1A | Corynorhinus townsendii | Townsends big-eared bat | Plecotus townsend | 124745 | Mammalia; Theria; Euth | GCA_026230055.1 | NCBI | mCorTow1.0.hap1 | Scaffold | 18.11.22 | UCLA | 23382908 | 174690156 |
| HLcorTow1B | Corynorhinus townsendii | Townsends big-eared bat | Plecotus townsend | 124745 | Mammalia; Theria; Euth | GCA_026230045.1 | NCBI | mCorTow1.0.hap2 | Scaffold | 18.11.22 | UCLA | 22150609 | 177756282 |
| HLcorTown2A | Corynorhinus townsendii | Townsends big-eared bat | Plecotus townsend | 124745 | Mammalia; Theria; Euth | GCA_026230055.2 | NCBI | mCorTow1.1.hap1 | Chromosome | 17.12.25 | UCLA | 23451255 | 174690256 |
| HLcraRufo1 | Craseomys rufocanus | Gray red-backed vole | Myodes sikotanens | 2929754 | Mammalia; Theria; Euth | GCA_062064444.1 | NCBI | ASM62064444v1 | Chromosome | 27.10.26 | _MUSCLE | 73884205 | 88306792 |
| HLcraTho1 | Craseonycteris thonglongyai | hog-nosed bat | | 208972 | Mammalia; Theria; Euth | GCA_004027555.1 | NCBI | CraTho_v1_BIUU | Scaffold | 16.01.19 | Broad Institute | 23218 | 25762 |
| HLcraTho2A | Craseonycteris thonglongyai | hog-nosed bat | | 208972 | Mammalia; Theria; Euth | GCA_985607335.1 | Bat1K 21 Families project; Morales et al. Nature 2026 | | | 06.06.23 | | 52528329 | 146141414 |
| HLcriAns1 | Cricetomys ansorgei | southern giant pouched rat | | 1157628 | Mammalia; Theria; Euth | DNA Zoo Consortium | DNA Zoo Consortium | | | 18.07.22 | | 13581387 | 49543905 |
| HLcriGam1 | Cricetomys gambianus | Gambian giant pouched rat | Gambian pouched | 10085 | Mammalia; Theria; Euth | GCA_004027575.1 | NCBI | CriGam_v1_BIUU | Scaffold | 16.01.19 | Broad Institute | 80761 | 110049 |

### Supplementary Table 7: Mammalian genomes aligned to the human, mouse, rat, naked mole rat, and Masai giraffe T2T assemblies.

Reference species are in bold.

| Assembly name | Species | Common name | Other species names | Species Taxonomy ID | Taxonomic Lineage | NCBI accession | Source of assembly | NCBI assembly name | NCBI assembly status | Submission date | Submitter organization | contig N50 (bp) | scaffold N50 (bp) |
|---|---|---|---|---|---|---|---|---|---|---|---|---|---|
| HLcriGri3 | Cricetulus griseus | Chinese hamster | Cricetulus baraben | 10029 | Mammalia; Theria; Euth | GCA_003668045.1 | NCBI | CriGri-PICR | Scaffold | 21.10.18 | CHO Genome Community | 2098530 | 19581774 |
| HLcriCri1 | Cricetus cricetus | Black-bellied hamster | common hamster,M | 10034 | Mammalia; Theria; Euth | GCA_964304595.1 | NCBI | mCriCri2.1 | Chromosome | 06.11.24 | Centro Nacional de An√°lisis | 47690202 | 305542590 |
| HLcroGuel1 | Crocidura gueldenstaedtii | Guldenstadts white-toothed shrew | Sorex GuÃàldensta | 458323 | Mammalia; Theria; Euth | GCA_965212715.2 | NCBI | mCroZim1.2 | Chromosome | 07.07.25 | Genoscope CEA | 28351139 | 127229103 |
| HLcroZim1 | Crocidura zimmermanni | Zimmermanns shrew | | 387912 | Mammalia; Theria; Euth | GCA_965212715.1 | NCBI | mCroZim1.1 | Chromosome | 20.03.25 | Genoscope CEA | 28351139 | 127229103 |
| HLcroCro2 | Crocuta crocuta | spotted hyena | | 9678 | Mammalia; Theria; Euth | DNA Zoo Consortium | DNA Zoo Consortium | | | 26.02.21 | | 60238 | 101812163 |
| HLcryFer2 | Cryptoprocta ferox | fossa | | 94188 | Mammalia; Theria; Euth | DNA Zoo Consortium | DNA Zoo Consortium | | | 31.07.20 | | 123817 | 107277967 |
| HLcryPar1 | Cryptotis parvus | least shrew | Cryptotis parva,Sor | 183661 | Mammalia; Theria; Euth | GCA_021461705.1 | NCBI | Cryptotis parva assembly 1.0 | Contig | 13.01.22 | National Institutes of Health | 112257 | 112257 |
| HLcteGun1 | Ctenodactylus gundi | northern gundi | gundi | 10166 | Mammalia; Theria; Euth | GCA_004027205.1 | NCBI | CteGun_v1_BIUU | Scaffold | 16.01.19 | Broad Institute | 218543 | 354548 |
| HLcteGund2A | Ctenodactylus gundi | Northern gundi | gundi | 10166 | Mammalia; Theria; Euth | GCA_048771875.1 | NCBI | mCteGun2.hap1 | Chromosome | 21.03.25 | Vertebrate Genomes Project | 38834406 | 108787391 |
| HLcteSoc1 | Ctenomys sociabilis | social tuco-tuco | | 43321 | Mammalia; Theria; Euth | GCA_004027165.1 | NCBI | CteSoc_v1_BIUU | Scaffold | 16.01.19 | Broad Institute | 37562 | 49073 |
| HLcuoAlpi1 | Cuon alpinus | Dhole | Canis alpinus | 68730 | Mammalia; Theria; Euth | GCA_060956735.1 | NCBI | ASM6095673v1 | Chromosome | 08.09.26 | Qufu Normal Univercity | 40951546 | 63772369 |
| HLcynVol1 | Cynocephalus volans | Philippine flying lemur | Lemur volans | 110931 | Mammalia; Theria; Euth | GCA_027409185.1 | NCBI | mCynVol1.pri | Chromosome | 28.12.22 | Vertebrate Genomes Project | 69195939 | 165781880 |
| HLcynMexi1 | Cynomops mexicanus | Mexican dog-faced bat | Cynomops greenha | 1833835 | Mammalia; Theria; Euth | GCA_976999295.1 | NCBI | Cymx_v3.1 | Scaffold | 08.11.25 | Instituto Politecnico Naciona | 21894575 | 81961660 |
| HLcynGun1 | Cynomys gunnisoni | Gunnisons prairie dog | | 45479 | Mammalia; Theria; Euth | GCA_011316645.1 | NCBI | ASM1131664v1 | Scaffold | 16.03.20 | Smithsonian Herndon Data C | 687762 | 824613 |
| HLcynLudo1 | Cynomys ludovicianus | Black-tailed prairie dog | Arctomys ludovician | 45480 | Mammalia; Theria; Euth | GCA_052576455.1 | NCBI | ASM5257645v1 | Scaffold | 12.09.25 | Smithsonian Institution | 567348 | 1032944 |
| HLcynBra1 | Cynopterus brachyotis | lesser short-nosed fruit bat | | 58060 | Mammalia; Theria; Euth | GCA_009793145.1 | NCBI | ASM979314v1 | Scaffold | 23.12.19 | National University of Singap | 16627 | 251278 |
| HLcynSph1 | Cynopterus sphinx | Indian short-nosed fruit bat | greater short-nosed | 9400 | Mammalia; Theria; Euth | GCA_030015415.1 | NCBI | ASM3001541v1 | Chromosome | 16.05.23 | Wuhan University | 84235024 | 145152962 |
| HLcynSph2 | Cynopterus sphinx | Indian short-nosed fruit bat | Vespertilio sphinx,g | 9400 | Mammalia; Theria; Euth | Sciencedb https://doi.org | Sciencedb https://doi.org/10.57760/sciencedb.11285 | | | 26.12.24 | | 22469 | 90092534 |
| HLdamDam1 | Dama dama | fallow deer | Texas fallow deers, | 30532 | Mammalia; Theria; Euth | GCF_033118175.1 | NCBI | ASM3311817v1 | Chromosome | 02.11.23 | University of Central Lancas | 68791581 | 77069784 |
| HLdamDama2 | Dama dama | Fallow deer | Texas fallow deers, | 30532 | Mammalia; Theria; Euth | GCA_048126745.1 | NCBI | DamDam1_v1.mat | Chromosome | 27.02.25 | University of Copenhagen | 49431082 | 76496593 |
| HLdamLun1 | Damaliscus lunatus | topi | | 9929 | Mammalia; Theria; Euth | GCA_006408505.1 | NCBI | CTB | Scaffold | 24.06.19 | Northwestern Polytechnical | 38843 | 1166796 |
| HLdasPun1 | Dasyprocta punctata | punctate agouti | Central American a | 34846 | Mammalia; Theria; Euth | GCA_004363535.1 | NCBI | DasPun_v1_BIUU | Scaffold | 22.03.19 | Broad Institute | 38650 | 43703 |
| HLdasNov4 | Dasypus novemcinctus | nine-banded armadillo | | 9361 | Mammalia; Theria; Euth | GCF_030445035.1 | NCBI | mDasNov1.hap2 | Chromosome | 13.07.23 | Vertebrate Genomes Project | 14295626 | 130056132 |
| HLdasNove5A | Dasypus novemcinctus | Nine-banded armadillo | Dasypus fenestratu | 9361 | Mammalia; Theria; Euth | GCF_030445035.2 | NCBI | mDasNov1.1.hap2 | Chromosome | 13.07.23 | Vertebrate Genomes Project | 13963394 | 127081865 |
| HLdasByrn1 | Dasyuroides byrnei | Kowari | Dasycercus byrnei | 32544 | Mammalia; Theria; Meta | GCA_053524995.1 | NCBI | mDasByr.1.2_20251403 | Scaffold | 18.11.25 | University of Sydney | 4141739 | 620710154 |
| HLdasMacu1 | Dasyurus maculatus | Spotted-tailed quoll | Viverra maculata | 9281 | Mammalia; Theria; Meta | GCA_048593285.1 | NCBI | ASM4859328v1 | Chromosome | 17.03.25 | University of Connecticut | 93424779 | 622380813 |
| HLdasViv1 | Dasyurus viverrinus | eastern quoll | | 9279 | Mammalia; Theria; Meta | GCA_020854095.1 | NCBI | UniMelb_DasViv_v1.0 | Chromosome | 12.11.21 | The University of Melbourne | 13753271 | 628486596 |
| HLdauMad1 | Daubentonia madagascariensi | aye-aye | | 31869 | Mammalia; Theria; Euth | GCA_004027145.1 | NCBI | DauMad_v1_BIUU | Scaffold | 16.01.19 | Broad Institute | 298834 | 379919 |
| HLdauMad2 | Daubentonia madagascariensi | aye-aye | | 31869 | Mammalia; Theria; Euth | GCA_023783475.1 | NCBI | ASM2378347v1 | Contig | 17.06.22 | BGI-Shenzhen | 27954151 | 27954151 |
| HLdelLeu2 | Delphinapterus leucas | beluga whale | beluga,white whale | 9749 | Mammalia; Theria; Euth | GCA_002288925.3 | NCBI | ASM228892v3 | Scaffold | 29.08.19 | BC Cancer Agency | 196689 | 31183418 |
| HLdelLeu4 | Delphinapterus leucas | beluga whale | beluga,Delphinus le | 9749 | Mammalia; Theria; Euth | GCA_035221355.1 | NCBI | mDelLeu1_p1.0 | Scaffold | 08.01.24 | Canada's Genomic Enterpris | 3310522 | 44354054 |
| HLdelDel2 | Delphinus delphis | saddleback dolphin | Black Sea dolphin,s | 9728 | Mammalia; Theria; Euth | GCA_030062865.1 | NCBI | ASM3006286v1 | Chromosome | 24.05.23 | First Institute of Oceanograp | 54231611 | 108933991 |
| HLdelDelp3 | Delphinus delphis | Saddleback dolphin | Black Sea dolphin,c | 9728 | Mammalia; Theria; Euth | GCA_030062865.2 | NCBI | ASM3006286v2 | Chromosome | 15.03.24 | First Institute of Oceanograp | 54231611 | 108933991 |
| HLderPhae1A | Dermanura phaeotis | Dwarf fruit-eating bat | Artibeus phaeotis,p | 40229 | Mammalia; Theria; Euth | GCA_051107565.1 | NCBI | mDerPha1.hap1 | Chromosome | 26.06.25 | Bat1K Project | 57954836 | 154617452 |
| HLderPhae1B | Dermanura phaeotis | Dwarf fruit-eating bat | pygmy fruit-eating b | 40229 | Mammalia; Theria; Euth | GCA_051107595.1 | NCBI | mDerPha1.hap2 | Chromosome | 26.06.25 | Bat1K Project | 101513163 | 156917333 |
| HLdesMos1 | Desmana moschata | Insectivores | Castor moschata | 182682 | Mammalia; Theria; Euth | GCA_965120235.1 | NCBI | Dmo_genome | Scaffold | 07.02.25 | Research Centre in Biodiver | 28485 | 55067 |
| HLdesRot15A | Desmodus rotundus | common vampire bat | vampire bat,Phyllos | 9430 | Mammalia; Theria; Euth | TBG Hillerlab | TBG Hillerlab | | | 25.05.23 | | 9037853 | 161147830 |
| HLdesRot15B | Desmodus rotundus | common vampire bat | vampire bat,Phyllos | 9430 | Mammalia; Theria; Euth | TBG Hillerlab | TBG Hillerlab | | | 29.08.23 | | 11272968 | 161066799 |
| HLdicSumHar2 | Dicerorhinus sumatrensis harri | Sumatran rhinoceros | | 310711 | Mammalia; Theria; Euth | GCA_014189135.1 | NCBI | NRM_Dsumatrensis_v1.fasta | Scaffold | 14.08.20 | Swedish Museum of Natural | 70892 | 54482381 |
| HLdicSum1 | Dicerorhinus sumatrensis suma | Sumatran rhinoceros | | 310712 | Mammalia; Theria; Euth | GCA_002844835.1 | NCBI | ASM284483v1 | Scaffold | 19.12.17 | Marshall University Genomic | 89455 | 614498 |
| HLdicSumaSum3A | Dicerorhinus sumatrensis suma | Sumatran rhinoceros | Rhinoceros sumatr | 310712 | Mammalia; Theria; Euth | GCA_060039915.1 | NCBI | mDicSum1.hap1 | Chromosome | 12.08.26 | Vertebrate Genomes Project | 23513502 | 67012138 |
| HLdicBicMin2 | Diceros bicornis minor | black rhinoceros | Rhinoceros bicornis | 77932 | Mammalia; Theria; Euth | GCA_020826845.1 | NCBI | mDicBic1.mat.cur | Chromosome | 10.11.21 | Vertebrate Genomes Project | 28468213 | 65026825 |
| HLdicTor1 | Dicrostonyx torquatus | Arctic lemming | Mus lenensis | 85952 | Mammalia; Theria; Euth | GCA_028555095.1 | NCBI | ASM2855509v1 | Scaffold | 08.02.23 | University of Alaska Fairban | 22796 | 5983314 |
| HLdidVir1 | Didelphis virginiana | North American opossum | Didelphis marsupia | 9267 | Mammalia; Theria; Meta | DNA Zoo Consortium | DNA Zoo Consortium | | | 03.09.20 | | 36692 | 245356608 |
| HLdinBra1 | Dinomys branickii | pacarana | Dinomys branicki | 108858 | Mammalia; Theria; Euth | GCA_004027595.1 | NCBI | DinBra_v1_BIUU | Scaffold | 16.01.19 | Broad Institute | 64805 | 77918 |
| HLdipMer1 | Dipodomys merriami | Merriams kangaroo rat | | 94247 | Mammalia; Theria; Euth | GCA_024711535.1 | NCBI | mDipMer1.0.p | Scaffold | 18.08.22 | UCLA | 7443915 | 13535215 |
| dipOrd2 | Dipodomys ordii | Ords kangaroo rat | | 10020 | Mammalia; Theria; Euth | GCF_000151885.1 | NCBI | Dord_2.0 | Scaffold | 12.12.14 | Baylor College of Medicine | 48087 | 11931245 |
| HLdipSpe1 | Dipodomys spectabilis | banner-tailed kangaroo rat | | 105255 | Mammalia; Theria; Euth | GCF_019054845.1 | NCBI | ASM1905484v1 | Contig | 29.06.21 | Auburn University | 9612466 | 9612466 |
| HLdipSte1 | Dipodomys stephensi | Stephenss kangaroo rat | | 323379 | Mammalia; Theria; Euth | GCA_004024685.1 | NCBI | DipSte_v1_BIUU | Scaffold | 15.01.19 | Broad Institute | 30710 | 36811 |
| HLdipSag1 | Dipus sagitta | northern three-toed jerboa | Mus sagitta | 73863 | Mammalia; Theria; Euth | GCA_036346955.1 | NCBI | IOZCAS_Dsag_1.1 | Chromosome | 05.02.24 | INSTITUTE OF ZOOLOGY, | 28651707 | 147241050 |
| HLdolPat1 | Dolichotis patagonum | Patagonian cavy | Patagonian mara | 29091 | Mammalia; Theria; Euth | GCA_004027295.1 | NCBI | DolPat_v1_BIUU | Scaffold | 16.01.19 | Broad Institute | 27983 | 31026 |
| HLhipCyc2 | Doryrhina cyclops | cyclops roundleaf bat | Hipposideros cyclo | 249021 | Mammalia; Theria; Euth | GCA_043880285.1 | NCBI, Bat1K | | | 02.10.21 | | 14255823 | 154073572 |
| HLdroGli1 | Dromiciops gliroides | monito del monte | Dromiciops australi | 33562 | Mammalia; Theria; Meta | GCF_019393635.1 | NCBI | mDroGli1.pri | Chromosome | 03.08.21 | Vertebrate Genomes Project | 38230856 | 670775900 |
| HLdugDug1 | Dugong dugon | dugong | | 29137 | Mammalia; Theria; Euth | GCA_015147995.1 | NCBI | D_dugong_scaffold_01 | Scaffold | 31.08.20 | Environmental Genomics Of | 19047 | 31096 |
| HLdugDug2 | Dugong dugon | dugong | | 29137 | Mammalia; Theria; Euth | PMID 35119923 | PMID 35119923 | | | 24.02.22 | | 149650 | 3110431 |
| HLdugDugo3A | Dugong dugon | Dugong | Trichechus dugon M | 29137 | Mammalia; Theria; Euth | GCA_030035585.1 | NCBI | mDugDug1.hap1 | Chromosome | 18.05.23 | Vertebrate Genomes Project | 57632671 | 140670990 |
| echTel2 | Echinops telfairi | small Madagascar hedgehog | Echinops telfairii,les | 9371 | Mammalia; Theria; Euth | GCF_000313985.1 | NCBI | EchTel2.0 | Scaffold | 28.11.12 | Broad Institute | 20428 | 45764842 |
| HLectAlb1A | Ectophylla alba | Honduran white bat | | 148036 | Mammalia; Theria; Euth | GCA_985607515.1 | Bat1K 21 Families project; Morales et al. Nature 2026 | | | 21.12.22 | | 35032423 | 151691930 |
| HLectAlb1B | Ectophylla alba | Honduran white bat | | 148036 | Mammalia; Theria; Euth | GCA_988273175.1 | Bat1K 21 Families project; Morales et al. Nature 2026 | | | 20.12.22 | | 29330495 | 152273193 |

### Supplementary Table 7: Mammalian genomes aligned to the human, mouse, rat, naked mole rat, and Masai giraffe T2T assemblies.

Reference species are in bold.

| Assembly name | Species | Common name | Other species names | Species Taxonomy ID | Taxonomic Lineage | NCBI accession | Source of assembly | NCBI assembly name | NCBI assembly status | Submission date | Submitter organization | contig N50 (bp) | scaffold N50 (bp) |
|---|---|---|---|---|---|---|---|---|---|---|---|---|---|
| HLeidDup1 | Eidolon dupreanum | Malagasy straw-colored fruit bat | Eidolon dupraenum | 58063 | Mammalia; Theria; Euth | GCA_028627145.1 | DNA Zoo Consortium | | | 15.10.20 | | 108606 | 101563129 |
| HLeidDupr2A | Eidolon dupreanum | Malagasy straw-colored fruit bat | Pteropus duprAÃÉ | 58063 | Mammalia; Theria; Euth | GCA_059749095.1 | NCBI | mEidDup1.hap1 | Chromosome | 03.08.26 | Vertebrate Genomes Project | 52322063 | 129550246 |
| HLeidHel2 | Eidolon helvum | straw-colored fruit bat | | 77214 | Mammalia; Theria; Euth | DNA Zoo Consortium | DNA Zoo Consortium | | | 06.02.19 | | 12384 | 81966912 |
| HLeirBar1 | Eira barbara | Tayra | Mustela barbara | 204263 | Mammalia; Theria; Euth | GCA_020311275.1 | NCBI | ASM2031127v1 | Scaffold | 05.10.21 | Leibniz Institute for Zoo and | 285064 | 42537617 |
| HLelaDav1 | Elaphurus davidianus | Pere Davids deer | milu,Cervus davidia | 43332 | Mammalia; Theria; Euth | GCA_002443075.1 | NCBI | Milu1.0 | Scaffold | 04.10.17 | Nanjing Normal University | 59950 | 2844142 |
| eleEdw1 | Elephantulus edwardii | Cape elephant shrew | Cape long-eared el | 28737 | Mammalia; Theria; Euth | GCF_000299155.1 | NCBI | EleEdw1.0 | Scaffold | 10.10.12 | Broad Institute | 24219 | 15011382 |
| HLeleMax2 | Elephas maximus indicus | Asiatic elephant | Indian elephant,Asi | 99487 | Mammalia; Theria; Euth | GCA_024166365.1 | NCBI | mEleMax1 primary haplotype | Chromosome | 06.07.22 | Vertebrate Genomes Project | 87987108 | 127432672 |
| HLeleMaxInd3A | Elephas maximus indicus | Asiatic elephant | Indian elephant,Asi | 99487 | Mammalia; Theria; Euth | GCF_024166365.1 | NCBI | mEleMax1 primary haplotype | Chromosome | 06.07.22 | Vertebrate Genomes Project | 87987108 | 127432672 |
| HLeliQue1A | Eliomys quercinus | garden dormouse | Mus quercinus | 53277 | Mammalia; Theria; Euth | GCA_051143605.1 | NCBI | | | 26.10.23 | | 51740598 | 108114398 |
| HLeliQue1B | Eliomys quercinus | garden dormouse | Mus quercinus | 53277 | Mammalia; Theria; Euth | GCA_051143595.1 | NCBI | | | 26.10.23 | | 45399149 | 107541173 |
| HLellTal1 | Ellobius talpinus | Northern mole vole | | 329620 | Mammalia; Theria; Euth | GCA_001685095.1 | NCBI | ETalpinus_0.1 | Scaffold | 14.07.16 | Erasmus medical center (Era | 8259 | 15246 |
| enhLutKen1 | Enhydra lutris kenyoni | sea otter | | 391180 | Mammalia; Theria; Euth | GCF_002288905.1 | NCBI | ASM228890v2 | Scaffold | 11.09.17 | BC Cancer Agency | 244529 | 38751465 |
| enhLutNer1 | Enhydra lutris nereis | sea otter | | 1049777 | Mammalia; Theria; Euth | GCA_006410715.1 | NCBI | ASM641071v1 | Scaffold | 24.06.19 | UCLA | 23473 | 9763901 |
| HLeonSpe2A | Eonycteris spelaea | lesser dawn bat | | 58065 | Mammalia; Theria; Euth | GCA_062009622.1 | Bat1K 21 Families project; Morales et al. Nature 2026 | | | 15.10.21 | | 40266976 | 117798616 |
| HLeonSpe2B | Eonycteris spelaea | lesser dawn bat | | 58065 | Mammalia; Theria; Euth | GCA_062009626.1 | Bat1K | | | 15.10.21 | | 76261826 | 118446067 |
| HLeosFon1 | Eospalax fontanierii | Chinese zokor | Myospalax fontanie | 146134 | Mammalia; Theria; Euth | GCA_035773235.1 | NCBI | ASM3577323v1 | Chromosome | 24.01.24 | Lanzhou University | 59200000 | 82041474 |
| HLeosRufe1 | Eospalax rufescens | Qinling zokor | Myotalpa rufescens | 146137 | Mammalia; Theria; Euth | GCA_057930555.1 | NCBI | Eruf_1.0 | Chromosome | 04.06.26 | School of Life Sciences | 38956688 | 90329371 |
| HLepoLabi3A | Epomophorus labiatus | Little epauletted fruit bat | Pteropus labiatus | 903567 | Mammalia; Theria; Euth | Ken Field & Hiller lab | Ken Field & Hiller lab | | | 14.05.26 | | 73393494 | 116063644 |
| HLepoLabi3B | Epomophorus labiatus | Little epauletted fruit bat | Pteropus labiatus | 903567 | Mammalia; Theria; Euth | Ken Field & Hiller lab | Ken Field & Hiller lab | | | 18.05.26 | | 78949022 | 119257613 |
| HLeptFus3 | Eptesicus fuscus | big brown bat | Vespertilio fuscus | 29078 | Mammalia; Theria; Euth | GCF_027574615.1 | NCBI | DD_ASM_mEF_20220401 | Chromosome | 09.01.23 | Bat1K | 49033427 | 102817582 |
| HLequAsi3 | Equus asinus | ass | African wild ass,do | 9793 | Mammalia; Theria; Euth | GCA_016077325.1 | NCBI | EquAsi1.0 | Chromosome | 15.12.20 | Dairy Cattle Research Cente | 25075547 | 98598843 |
| HLequAsin4 | Equus asinus | Ass | African wild ass,Afr | 9793 | Mammalia; Theria; Euth | GCF_041296235.1 | NCBI | EquAss-T2T_v2 | Chromosome | 12.12.24 | University of Kentucky | 102829910 | 101318199 |
| HLequAsin5 | Equus asinus | Donkey | ass,African ass,don | 9793 | Mammalia; Theria; Euth | GCA_052445885.1 | NCBI | ASM5244588v1 | Chromosome | 04.09.25 | Inner Mongolia University | 99746532 | 99746532 |
| HLequAsiAsi2 | Equus asinus asinus | ass | domestic ass,donke | 83772 | Mammalia; Theria; Euth | GCA_003033725.1 | NCBI | ASM303372v1 | Scaffold | 04.04.18 | Centre for GeoGenetics | 134070 | 15144613 |
| HLequCaba4 | Equus caballus | Horse | Equus przewalskii f | 9796 | Mammalia; Theria; Euth | GCF_041296265.1 | NCBI | TB-T2T | Chromosome | 16.08.24 | University of Kentucky | 99223387 | 99223387 |
| HLequCaba5 | Equus caballus | Horse | Equus przewalskii f | 9796 | Mammalia; Theria; Euth | GCA_052818215.1 | NCBI | T2T-horse1.0 | Complete Genome | 24.09.25 | China Agricultural University | 100959084 | 100959084 |
| equCab3 | Equus caballus | horse | Equus przewalskii f | 9796 | Mammalia; Theria; Euth | GCF_002863925.1 | NCBI | EquCab3.0 | Chromosome | 05.01.18 | University of Louisville | 1502753 | 87230776 |
| HLequGrev1A | Equus grevyi | Grevys zebra | | 9792 | Mammalia; Theria; Euth | GCA_057876975.1 | NCBI | mEquGre1.hap1 | Chromosome | 03.06.26 | Vertebrate Genomes Project | 56690318 | 132067815 |
| HLequKian1 | Equus kiang | Kiang | | 94398 | Mammalia; Theria; Euth | GCA_052150635.1 | NCBI | ASM5215063v1 | Complete Genome | 19.08.25 | Inner Mongolia University | 107027433 | 107027433 |
| HLequPrze2 | Equus przewalskii | Przewalskis horse | Equus caballus prz | 9798 | Mammalia; Theria; Euth | GCF_037783145.1 | NCBI | EquPr2 | Chromosome | 01.04.24 | University of Minnesota | 25995503 | 85145959 |
| equPrz1 | Equus przewalskii | Przewalskis horse | Equus ferus przewa | 9798 | Mammalia; Theria; Euth | GCF_000696695.1 | NCBI | Burgud | Scaffold | 05.06.14 | College of Animal Science, I | 57610 | 513800 |
| HLequQua2 | Equus quagga | plains zebra | Equus burchellii qu | 89248 | Mammalia; Theria; Euth | GCF_021613505.1 | NCBI | UCLA_HA_Equagga_1.0 | Chromosome | 31.01.22 | University of California Los A | 427941 | 122556673 |
| HLequQuaBoe1 | Equus quagga boehmi | Grants zebra | Equus quagga boe | 89250 | Mammalia; Theria; Euth | DNA Zoo Consortium | DNA Zoo Consortium | | | 01.08.20 | | 89245 | 114504116 |
| HLequQua1 | Equus quagga quagga | quagga | Equus quagga,Burc | 89252 | Mammalia; Theria; Euth | DNA Zoo Consortium | DNA Zoo Consortium | | | 12.04.21 | | 89245 | 114504116 |
| HLequZeb1 | Equus zebra | mountain zebra | | 9791 | Mammalia; Theria; Euth | DNA Zoo Consortium | DNA Zoo Consortium | | | 19.02.21 | | 182436 | 150600390 |
| HLereDor3 | Erethizon dorsatum | North American porcupine | | 34844 | Mammalia; Theria; Euth | GCA_028451465.1 | NCBI | mEreDor1.pri | Chromosome | 06.02.23 | Vertebrate Genomes Project | 19239546 | 127995937 |
| HLeriBar1 | Erignathus barbatus | bearded seal | | 39304 | Mammalia; Theria; Euth | DNA Zoo Consortium | DNA Zoo Consortium | | | 03.07.20 | | 45719 | 133069726 |
| HLeriEur3 | Erinaceus europaeus | western European hedgehog | European hedgeho | 9365 | Mammalia; Theria; Euth | GCF_950295315.1 | NCBI | mEriEur2.1 | Chromosome | 01.05.23 | WELLCOME SANGER INST | 999919 | 126757761 |
| HLeroBom1A | Erophylla bombifrons | brown flower bat | Phyllonycteris bom | 290569 | Mammalia; Theria; Euth | GCA_985607435.1 | Bat1K 21 Families project; Morales et al. Nature 2026 | | | 19.01.24 | | 84416046 | 169080660 |
| HLeryPat3 | Erythrocebus patas | red guenon | patas monkey,huss | 9538 | Mammalia; Theria; Euth | GCA_023783455.1 | NCBI | ASM2378345v1 | Contig | 17.06.22 | BGI-Shenzhen | 18747272 | 18747272 |
| HLescRob3 | Eschrichtius robustus | grey whale | gray whale,Californ | 9764 | Mammalia; Theria; Euth | GCA_028021215.1 | NCBI | mEscRob2.pri | Chromosome | 31.01.23 | Vertebrate Genomes Project | 39209000 | 126538682 |
| HLeubAus1 | Eubalaena australis | Southern right whale | | 160595 | Mammalia; Theria; Euth | DNA Zoo Consortium | DNA Zoo Consortium | | | 29.01.21 | | 37826 | 112042483 |
| HLeubGla2 | Eubalaena glacialis | North Atlantic right whale | Balaena glacialis,no | 27606 | Mammalia; Theria; Euth | GCF_028564815.1 | NCBI | mEubGla1.1.hap2.+ XY | Chromosome | 09.02.23 | Vertebrate Genomes Project | 37467374 | 129620717 |
| HLeubJap1 | Eubalaena japonica | North Pacific right whale | | 302098 | Mammalia; Theria; Euth | GCA_004363455.1 | NCBI | EubJap_v1_BIUU | Scaffold | 22.03.19 | Broad Institute | 34866 | 39813 |
| HLeudTho1 | Eudorcas thomsonii | Thomsons gazelle | Gazella thomsonii,E | 69308 | Mammalia; Theria; Euth | GCA_006408755.1 | NCBI | TMG | Scaffold | 24.06.19 | Northwestern Polytechnical | 137476 | 1581717 |
| HLeulCoro1 | Eulemur coronatus | Crowned lemur | Lemur coronatus | 13514 | Mammalia; Theria; Euth | GCA_963574965.1 | NCBI | PGDP_EulCor | Scaffold | 30.10.23 | IBE(CSIC-UNIVERSITAT PO | 44663 | 44663 |
| HLeulFla1 | Eulemur flavifrons | Sclaters lemur | Eulemur macaco fla | 87288 | Mammalia; Theria; Euth | DNA Zoo Consortium | DNA Zoo Consortium | | | 01.09.20 | | 26840 | 156661540 |
| HLeulFul1 | Eulemur fulvus | brown lemur | Lemur fulvus,Pette | 13515 | Mammalia; Theria; Euth | GCA_004027275.1 | NCBI | EulFul_v1_BIUU | Scaffold | 16.01.19 | Broad Institute | 21310 | 22561 |
| HLeulCol1 | Eulemur fulvus collaris | brown lemur | Lemur fulvus,Pette | 47178 | Mammalia; Theria; Euth | DNA Zoo Consortium | DNA Zoo Consortium | | | 11.07.22 | | 43549 | 109878484 |
| eulMac1 | Eulemur macaco | black lemur | Petterus macaco,Le | 30602 | Mammalia; Theria; Euth | GCA_001262655.1 | NCBI | Emacaco_refEf_BWA_onerc | Scaffold | 06.08.15 | University of Chicago | 20038 | 405987 |
| HLeulMon1 | Eulemur mongoz | mongoose lemur | Lemur mongoz | 34828 | Mammalia; Theria; Euth | DNA Zoo Consortium | DNA Zoo Consortium | | | 08.09.20 | | 37662 | 82429097 |
| HLeulRuf1 | Eulemur rufifrons | Bennetts brown lemur | | 859984 | Mammalia; Theria; Euth | GCA_041146395.1 | NCBI | OSU_ERuf_1 | Chromosome | 16.08.24 | Oregon State University | 89959899 | 100874195 |
| HLeumJub1 | Eumetopias jubatus | Steller sea lion | Phoca jubata,north | 34886 | Mammalia; Theria; Euth | GCA_004028035.1 | NCBI | ASM402803v1 | Scaffold | 15.01.19 | Canada's Genomic Enterpris | 242372 | 14018600 |
| HLeumJuba2 | Eumetopias jubatus | Steller sea lion | Phoca jubata,north | 34886 | Mammalia; Theria; Euth | GCA_037043125.1 | NCBI | mEumJub1_p1.0 | Scaffold | 07.03.24 | Canada's Genomic Enterpris | 61020890 | 142604627 |
| HLeumNan1A | Eumops nanus | Northern Dwarf Bonneted Bat | Eumops bonariens | 1246553 | Mammalia; Theria; Euth | GCA_058972175.1 | Bat1K 21 Families project; Morales et al. Nature 2026 | | | 01.09.24 | | 66316130 | 114501365 |
| HLfelCatu10 | Felis catus | Domestic cat | cats,cat,Korat cats, | 9685 | Mammalia; Theria; Euth | GCA_051911835.1 | NCBI | F.catus_OcraZ1_1.0 | Complete Genome | 11.08.25 | Ocra Biotechnology Co., Lim | 149421202 | 149421202 |
| felCat9 | Felis catus | domestic cat | Felis domesticus,ca | 9685 | Mammalia; Theria; Euth | GCF_000181335.3 | NCBI | Felis_catus_9.0 | Chromosome | 20.11.17 | Genome Sequencing Center | 41915695 | 83967707 |
| HLfelCha1 | Felis chaus | jungle cat | | 61376 | Mammalia; Theria; Euth | GCA_019924945.1 | NCBI | FelChav1.0 | Chromosome | 14.09.21 | Texas A&M University | 91188488 | 148552997 |
| HLfelNig2 | Felis nigripes | black-footed cat | | 61379 | Mammalia; Theria; Euth | DNA Zoo Consortium | DNA Zoo Consortium | | | 11.04.21 | | 50376 | 139656774 |

### Supplementary Table 7: Mammalian genomes aligned to the human, mouse, rat, naked mole rat, and Masai giraffe T2T assemblies.

Reference species are in bold.

| Assembly name | Species | Common name | Other species names | Species Taxonomy ID | Taxonomic Lineage | NCBI accession | Source of assembly | NCBI assembly name | NCBI assembly status | Submission date | Submitter organization | contig N50 (bp) | scaffold N50 (bp) |
|---|---|---|---|---|---|---|---|---|---|---|---|---|---|
| HLfukAnse1 | Fukomys anselli | Ansells mole-rat | Coetomys anselli,C | 261002 | Mammalia; Theria; Euth | GCA_053478225.1 | NCBI | DKFZ_Fans_1.0 | Chromosome | 14.11.25 | German Cancer Research C | 21598940 | 72399386 |
| HLfukDam2 | Fukomys damarensis | Damara mole-rat | Damara mole rat,C | 885580 | Mammalia; Theria; Euth | GCA_012274545.1 | NCBI | DMR_v1.0_HiC | Scaffold | 13.04.20 | DNA Zoo Consortium | 44756 | 62586000 |
| HLfurHor1 | Furipterus horrens | thumbless bat | | 148082 | Mammalia; Theria; Euth | GCA_987537825.1 | Bat1K 21 Families project; Morales et al. Nature 2026 | | | 22.11.21 | | 39349873 | 193909341 |
| HLgalMoh1 | Galago moholi | Moholi bushbaby | Galago senegalens | 30609 | Mammalia; Theria; Euth | GCA_023783435.1 | NCBI | ASM2378343v1 | Contig | 17.06.22 | BGI-Shenzhen | 583552 | 583552 |
| HLgalSen1 | Galago senegalensis | Senegal galago | northern lesser bus | 9465 | Mammalia; Theria; Euth | GCA_963575145.1 | NCBI | PGDP_GalSen | Scaffold | 31.10.23 | IBE(CSIC-UNIVERSITAT PO | 30883 | 30883 |
| HLgalPyr1 | Galemys pyrenaicus | Pyrenean desman | Pyrenean desman | 202257 | Mammalia; Theria; Euth | GCA_019455555.1 | NCBI | Gpyr_1.0 | Scaffold | 05.08.21 | Institute of Evolutionary Biolo | 64544 | 8503682 |
| HLgalVar2 | Galeopterus variegatus | Sunda flying lemur | Cynocephalus varie | 482537 | Mammalia; Theria; Euth | GCA_004027255.2 | NCBI | GalVar_v2_BIUU_UCD | Scaffold | 15.07.19 | Broad Institute | 34666 | 7885395 |
| HLgarKeen1A | Gardnerycteris keenani | Keenans Hairy-nosed Bat | Mimon crenulatum | 2358194 | Mammalia; Theria; Euth | GCA_050655435.1 | NCBI | mGarKee1.hap1 | Chromosome | 02.06.25 | Bat1K Project | 58415411 | 171193413 |
| HLgarKeen1B | Gardnerycteris keenani | Keenans Hairy-nosed Bat | Mimon crenulatum | 2358194 | Mammalia; Theria; Euth | GCA_050655445.1 | NCBI | mGarKee1.hap2 | Chromosome | 02.06.25 | Bat1K Project | 85586699 | 178810477 |
| HLgeoBur1 | Geomys bursarius | Plains pocket gopher | Mus bursarius | 27682 | Mammalia; Theria; Euth | GCA_040207655.1 | NCBI | GeBurs | Scaffold | 17.06.24 | Texas Tech University | 11757861 | 13070852 |
| HLgirCam2 | Giraffa camelopardalis | giraffe | | 9894 | Mammalia; Theria; Euth | DNA Zoo Consortium | DNA Zoo Consortium | | | 01.08.20 | | 45664 | 154205505 |
| HLgirCamAnt3 | Giraffa camelopardalis antiquo | Kordofan giraffe | giraffe | 439324 | Mammalia; Theria; Euth | GCA_018282235.1 | NCBI | ASM1828223v1 | Scaffold | 05.05.21 | Senckenberg Nature Resear | 228443 | 27504022 |
| HLgirCamRot3 | Giraffa camelopardalis rothsch | giraffe | | 2740528 | Mammalia; Theria; Euth | GCA_017591445.1 | NCBI | ASM1759144v1 | Chromosome | 30.03.21 | Northwestern Polytechnical | 11323477 | 158234173 |
| HLgirTip1 | Giraffa tippelskirchi | Masai giraffe | Giraffa camelopard | 439328 | Mammalia; Theria; Euth | GCA_001651235.1 | NCBI | ASM165123v1 | Scaffold | 20.05.16 | Pennsylvania State Universi | 47894 | 212164 |
| HLgirTip2 | Giraffa tippelskirchi | Masai giraffe | Giraffa camelopard | 439328 | Mammalia; Theria; Euth | GCA_013496395.1 | NCBI | ASM1349639v1 | Chromosome | 24.07.20 | University of California Davis | 25031 | 160341600 |
| **HLgirTipp3** | **Giraffa tippelskirchi** | **Masai giraffe** | **Giraffa camelopar** | **439328** | **Mammalia; Theria; Eut** | **GCF_054371585.1** | **NCBI** | **T2T-mGirTip1v1.2.pri** | **Complete Genom** | **06.01.26** | **Ruminant T2T** | **166642423** | **166642423** |
| HLglaSabr1 | Glaucomys sabrinus | Northern flying squirrel | Sciurus sabrinus | 45482 | Mammalia; Theria; Euth | GCA_058129135.1 | NCBI | mGlaSab1_p1.1 | Scaffold | 09.06.26 | Canada's national platform f | 51512442 | 138130982 |
| HLglaVol1 | Glaucomys volans | southern flying squirrel | | 64683 | Mammalia; Theria; Euth | GCA_020662805.1 | NCBI | ASM2066280v1 | Scaffold | 28.10.21 | Wildlife Research and Monit | 75533 | 452493 |
| HLgliGli1 | Glis glis | Fat dormouse | Myoxus glis | 41261 | Mammalia; Theria; Euth | GCA_004027185.1 | NCBI | GliGli_v1_BIUU | Scaffold | 16.01.19 | Broad Institute | 26062 | 30338 |
| HLgliGlis2A | Glis glis | Fat dormouse | Sciurus glis,Myoxus | 41261 | Mammalia; Theria; Euth | GCA_986694645.1 | NCBI | mGliGli1.hap1.1 | Chromosome | 31.08.26 | WELLCOME SANGER INST | 31592615 | 96597073 |
| HLgloMel3 | Globicephala melas | long-finned pilot whale | Globicephala melae | 9731 | Mammalia; Theria; Euth | GCA_963455315.1 | NCBI | mGloMel1.1 | Chromosome | 21.09.23 | WELLCOME SANGER INST | 3290841 | 105087932 |
| HLgloMut1A | Glossophaga mutica | Merriams long-tongued bat | | 2994998 | Mammalia; Theria; Euth | GCA_039655065.1 | NCBI | mGloMut1.hap1 | Chromosome | 17.05.24 | Bat1K Project | 77027013 | 169732090 |
| HLgloMut1B | Glossophaga mutica | Merriams long-tongued bat | | 2994998 | Mammalia; Theria; Euth | GCA_039656995.1 | NCBI | mGloMut1.hap2 | Chromosome | 17.05.24 | Bat1K Project | 72101253 | 169568502 |
| HLgloSor2 | Glossophaga soricina | Pallass long-tongued bat | | 27638 | Mammalia; Theria; Euth | Hiller lab, Senckenberg | Hiller lab, Senckenberg | | | 22.09.20 | | 27326300 | 169263504 |
| HLglyDav1A | Glyphonycteris daviesi | Daviess big-eared bat | Barticonycteris dav | 148064 | Mammalia; Theria; Euth | GCA_985607345.1 | Bat1K 21 Families project; Morales et al. Nature 2026 | | | 21.09.23 | | 77858990 | 159033365 |
| HLglyDav1B | Glyphonycteris daviesi | Daviess big-eared bat | Micronycteris davie | 148064 | Mammalia; Theria; Euth | GCA_988285775.1 | Bat1K 21 Families project; Morales et al. Nature 2026 | | | 21.09.23 | | 74965382 | 159648222 |
| HLgorBer1 | Gorilla beringei | Eastern gorilla | mountain gorilla,hig | 499232 | Mammalia; Theria; Euth | GCA_963575185.1 | NCBI | PGDP_GorBer | Scaffold | 02.11.23 | IBE(CSIC-UNIVERSITAT PO | 54617 | 54617 |
| HLgorGor7 | Gorilla gorilla | western gorilla | Troglodytes gorilla, | 9593 | Mammalia; Theria; Euth | GCA_029281585.3 | NCBI | | | 09.12.23 | | 150804130 | 150804130 |
| gorGor6 | Gorilla gorilla gorilla | western lowland gorilla | lowland gorilla,wes | 9595 | Mammalia; Theria; Euth | GCF_008122165.1 | NCBI | Kamilah_GGO_v0 | Chromosome | 28.08.19 | University of Washington | 9522971 | 26116462 |
| HLgraAgi1 | Gracilinanus agilis | Agile Gracile Mouse Opossum | | 191870 | Mammalia; Theria; Meta | GCA_016433145.1 | NCBI | AgileGrace | Chromosome | 29.12.20 | Nanjing Normal University | 73170 | 683521856 |
| HLgraSur1 | Grammomys surdaster | African woodland thicket rat | Grammomys dolich | 491861 | Mammalia; Theria; Euth | GCA_004785775.1 | NCBI | NIH_TR_1.0 | Scaffold | 12.04.19 | NIH Sequencing Center | 51731 | 8094907 |
| HLgraGri1 | Grampus griseus | Rissos dolphin | | 83653 | Mammalia; Theria; Euth | DNA Zoo Consortium | DNA Zoo Consortium | | | 26.02.21 | | 61551 | 93180659 |
| HLgraGris2A | Grampus griseus | Rissos dolphin | Delphinus griseus | 83653 | Mammalia; Theria; Euth | GCA_964374135.1 | NCBI | mGraGri1.hap1.1 | Chromosome | 29.11.24 | WELLCOME SANGER INST | 3106000 | 107608252 |
| HLgraKel3 | Graphiurus kelleni | savanna dormouse | Graphiurus parvus, | 1223622 | Mammalia; Theria; Euth | https://ngdc.cncb.ac.cn/g | https://ngdc.cncb.ac.cn/gwh/Assembly/84862/show; Ningyawen L | | | 11.04.20 | | 26642503 | 26642503 |
| HLgraMur1 | Graphiurus murinus | woodland dormouse | Graphiurus raptor | 51346 | Mammalia; Theria; Euth | GCA_004027655.1 | NCBI | GraMur_v1_BIUU | Scaffold | 16.01.19 | Broad Institute | 22138 | 28463 |
| HLgulGulLus2 | Gulo gulo luscus | American wolverine | Mustela gulo,Ursus | 2888765 | Mammalia; Theria; Euth | GCA_024510155.1 | NCBI | Gulo_gulo_luscus_R-V1.0 | Scaffold | 04.08.22 | The Hospital for Sick Childre | 36583552 | 143980113 |
| HLgymLea2 | Gymnobelideus leadbeateri | Leadbeaters possum | | 38618 | Mammalia; Theria; Meta | DNA Zoo Consortium | DNA Zoo Consortium | | | 02.02.21 | | 493667 | 317956571 |
| HLhalGry1 | Halichoerus grypus | gray seal | grey seal | 9711 | Mammalia; Theria; Euth | GCA_012393455.1 | NCBI | Tufts_HGry_1.1 | Scaffold | 16.04.20 | Cummings School of Veterin | 1011981 | 1033864 |
| HLhalGry2 | Halichoerus grypus | gray seal | grey seal | 9711 | Mammalia; Theria; Euth | DNA Zoo Consortium | DNA Zoo Consortium | | | 06.06.22 | | 61614 | 141565142 |
| HLhalGryp3A | Halichoerus grypus | Gray seal | grey seal,Phoca gry | 9711 | Mammalia; Theria; Euth | GCA_964656455.1 | NCBI | mHalGry1.hap1.1 | Chromosome | 02.01.25 | WELLCOME SANGER INST | 3750431 | 156124300 |
| HLhapAlao1 | Hapalemur alaotrensis | Lac Alaotra bamboo lemur | Hapalemur griseus | 3370048 | Mammalia; Theria; Euth | GCA_963574485.1 | NCBI | PGDP_HapAla | Scaffold | 30.10.23 | IBE(CSIC-UNIVERSITAT PO | 36188 | 36188 |
| HLharHar1 | Harpiocephalus harpia | hairy-winged bat | Vespertilio harpia | 124749 | Mammalia; Theria; Euth | Sciencedb https://doi.org | Sciencedb https://doi.org/10.57760/sciencedb.11285 | | | 26.12.24 | | 36067 | 8501880 |
| HLhelMal1 | Helarctos malayanus | Malayan sun bear | Ursus malayanus,s | 9634 | Mammalia; Theria; Euth | DNA Zoo Consortium | DNA Zoo Consortium | | | 21.05.21 | | 73286 | 59704986 |
| HLhelMalaEur2 | Helarctos malayanus euryspilu | Malayan sun bear | sun bear,Helarctos | 3844233 | Mammalia; Theria; Euth | GCA_060683795.1 | NCBI | mHelMal1.0.pri | Chromosome | 27.08.26 | University of California, Sant | 43916897 | 70528668 |
| HLhelPar1 | Helogale parvula | dwarf mongoose | | 210647 | Mammalia; Theria; Euth | GCA_004023845.1 | NCBI | HelPar_v1_BIUU | Scaffold | 15.01.19 | Broad Institute | 113567 | 179119 |
| HLpumYag1 | Herpailurus yagouaroundi | jaguarundi | Herpailurus yaguar | 1608482 | Mammalia; Theria; Euth | GCA_014898765.1 | NCBI | PumYag | Scaffold | 20.10.20 | Felidae consortium | 100211 | 49273425 |
| HLhetGla3 | Heterocephalus glaber | naked mole-rat | naked mole rat | 10181 | Mammalia; Theria; Euth | DNA Zoo Consortium | DNA Zoo Consortium | | | 29.01.21 | | 40135 | 100148522 |
| HLhetGla5 | Heterocephalus glaber | naked mole-rat | naked mole rat | 10181 | Mammalia; Theria; Euth | GCA_944319715.1 | NCBI | Naked mole-rat maternal | Chromosome | 01.07.22 | hospital for sick children | 3438577 | 95752777 |
| hetGla2 | Heterocephalus glaber | naked mole-rat | naked mole rat | 10181 | Mammalia; Theria; Euth | GCF_000247695.1 | NCBI | HetGla_female_1.0 | Scaffold | 17.02.12 | Broad Institute | 47778 | 20532749 |
| **HLhetGla6** | **Heterocephalus glaber** | **Naked mole-rat** | **naked mole rat** | **10181** | **Mammalia; Theria; Eut** | **GCA_988278965.1** | **NCBI, provided by Michael Wilson** | | | **23.04.26** | | **85705211** | **100908971** |
| HLhetGlab7 | Heterocephalus glaber | Naked mole-rat | naked mole rat | 10181 | Mammalia; Theria; Euth | GCA_988425695.1 | NCBI | mHetGla4.1.pri | Chromosome | 06.10.26 | Transylvanian Institute of Ne | 62179421 | 100751307 |
| HLhetBru2 | Heterohyrax brucei | yellow-spotted hyrax | Hyrax brucei | 77598 | Mammalia; Theria; Euth | GCA_028571685.1 | NCBI | mHetBru1.pri | Chromosome | 10.02.23 | Vertebrate Genomes Project | 78495281 | 139648372 |
| HLhexLib1 | Hexaprotodon liberiensis | pygmy hippopotamus | Choeropsis liberien | 56798 | Mammalia; Theria; Euth | GCA_023065765.1 | NCBI | ASM2306576v1 | Chromosome | 22.04.22 | northwestern polytechnology | 20244513 | 142594368 |
| HLhipBisu1 | Hippocamelus bisulcus | Chilean guemal | Equus bisulcus | 397614 | Mammalia; Theria; Euth | GCA_060697595.1 | NCBI | Hbis_v1.0 | Chromosome | 01.09.26 | Centro de Investigaciones e | 8748481 | 68564101 |
| HLhipAmp3 | Hippopotamus amphibius | hippopotamus | Hippopotamus amp | 9833 | Mammalia; Theria; Euth | GCA_004027065.2 | NCBI | HipAmp_v2_BIUU_UCD | Scaffold | 15.07.19 | Broad Institute | 76609 | 4444377 |
| HLhipAmp4 | Hippopotamus amphibius | hippopotamus | Hippopotamus amp | 9833 | Mammalia; Theria; Euth | GCA_023065835.1 | NCBI | ASM2306583v1 | Chromosome | 22.04.22 | northwestern polytechnology | 49478000 | 141669128 |
| HLhipAmphKib5A | Hippopotamus amphibius kibol | Hippopotamus | Hippopotamus amp | 575201 | Mammalia; Theria; Euth | GCF_030028045.1 | NCBI | mHipAmp2.hap2 | Chromosome | 18.05.23 | Vertebrate Genomes Project | 50348260 | 149218186 |
| HLhipAba1A | Hipposideros abae | Aba roundleaf bat | | 249020 | Mammalia; Theria; Euth | GCA_985612475.2 | Bat1K 21 Families project; Morales et al. Nature 2026 | | | 30.04.24 | | 10926040 | 180827067 |
| HLhipAba1B | Hipposideros abae | Aba roundleaf bat | | 249020 | Mammalia; Theria; Euth | GCA_988273185.2 | Bat1K 21 Families project; Morales et al. Nature 2026 | | | 30.04.24 | | 9158351 | 179353007 |

### Supplementary Table 7: Mammalian genomes aligned to the human, mouse, rat, naked mole rat, and Masai giraffe T2T assemblies.

Reference species are in bold.

| Assembly name | Species | Common name | Other species names | Species Taxonomy ID | Taxonomic Lineage | NCBI accession | Source of assembly | NCBI assembly name | NCBI assembly status | Submission date | Submitter organization | contig N50 (bp) | scaffold N50 (bp) |
|---|---|---|---|---|---|---|---|---|---|---|---|---|---|
| HLhipArm1 | Hipposideros armiger | great roundleaf bat | great leaf-nosed ba | 186990 | Mammalia; Theria; Euth | GCA_001890085.1 | NCBI | ASM189008v1 | Scaffold | 06.12.16 | SKLEC & IECR | 39863 | 2328177 |
| HLhipArm2 | Hipposideros armiger | great roundleaf bat | great Himalayan lea | 186990 | Mammalia; Theria; Euth | https://ngdc.cncb.ac.cn/ | https://ngdc.cncb.ac.cn/gwh/Assembly/86073/show; Huabin Zhao | | | 26.04.24 | | 52967232 | 174323644 |
| HLhipCaf1B | Hipposideros caffer | Sundevalls roundleaf bat | Rhinolophus caffer | 302402 | Mammalia; Theria; Euth | GCA_988272275.2 | Bat1K 21 Families project; Morales et al. Nature 2026 | | | 01.05.24 | | 19503910 | 169297843 |
| HLhipCaf1A | Hipposideros caffer | Sundevalls roundleaf bat | Rhinolophus caffer | 302402 | Mammalia; Theria; Euth | GCA_985611765.3 | Bat1K 21 Families project; Morales et al. Nature 2026 | | | 01.05.24 | | 20974076 | 172037936 |
| HLhipCaf2A | Hipposideros caffer | Sundevalls roundleaf bat | Rhinolophus caffer | 302402 | Mammalia; Theria; Euth | GCA_985608535.3 | Bat1K 21 Families project; Morales et al. Nature 2026 | | | 30.04.24 | | 33314000 | 181226822 |
| HLhipCaf2B | Hipposideros caffer | Sundevalls roundleaf bat | Rhinolophus caffer | 302402 | Mammalia; Theria; Euth | GCA_988273165.2 | Bat1K 21 Families project; Morales et al. Nature 2026 | | | 30.04.24 | | 26568504 | 136222983 |
| HLhipGal1 | Hipposideros galeritus | Cantors roundleaf bat | | 58069 | Mammalia; Theria; Euth | GCA_004027415.1 | NCBI | HipGal_v1_BIUU | Scaffold | 16.01.19 | Broad Institute | 33704 | 37985 |
| HLhipJon1A | Hipposideros jonesi | Joness roundleaf bat | | 584997 | Mammalia; Theria; Euth | GCA_985610605.3 | Bat1K 21 Families project; Morales et al. Nature 2026 | | | 30.04.24 | | 30697074 | 180836735 |
| HLhipJon1B | Hipposideros jonesi | Joness roundleaf bat | | 584997 | Mammalia; Theria; Euth | GCA_988273205.2 | Bat1K 21 Families project; Morales et al. Nature 2026 | | | 30.04.24 | | 42412498 | 175976933 |
| HLhipLar2 | Hipposideros larvatus | Intermediate roundleaf bat | | 175524 | Mammalia; Theria; Euth | GCA_043727955.1 | NCBI, Bat1K | | | 06.10.21 | | 19276934 | 176501180 |
| HLhipLar3 | Hipposideros larvatus | Intermediate roundleaf bat | Rhinolophus larvatu | 175524 | Mammalia; Theria; Euth | Sciencedb https://doi.org | Sciencedb https://doi.org/10.57760/sciencedb.11285 | | | 23.12.24 | | 32329 | 118242423 |
| HLhipPen1 | Hipposideros pendleburyi | Pendleburys leaf-nosed bat | Hipposideros turpis | 867831 | Mammalia; Theria; Euth | GCA_021464545.1 | NCBI | ASM2146454v1 | Scaffold | 14.01.22 | National Science and Techno | 72646 | 15398518 |
| HLhipSwi1 | Hipposideros swinhoii | Pratts roundleaf bat | Hipposideros pratti | 188569 | Mammalia; Theria; Euth | https://ngdc.cncb.ac.cn/ | https://ngdc.cncb.ac.cn/gwh/Assembly/86074/show; Huabin Zhao | | | 28.04.24 | | 58048914 | 175135807 |
| HLhipEqu1 | Hippotragus equinus | roan antelope | | 37186 | Mammalia; Theria; Euth | GCA_016433095.1 | NCBI | ASM1643309v1 | Scaffold | 29.12.20 | CIBIO, University of Porto | 237164 | 8357620 |
| HLhipNigNig2 | Hippotragus niger niger | sable antelope | | 82127 | Mammalia; Theria; Euth | DNA Zoo Consortium | DNA Zoo Consortium | | | 05.02.21 | | 44843 | 100235793 |
| HLholNanu1 | Holochilus nanus | Neotropical marsh rat | | 2975443 | Mammalia; Theria; Euth | GCA_050578075.1 | NCBI | assembly_HNA1B_v01 | Scaffold | 27.05.25 | Universidade Estadual Pauli | 15080 | 42754 |
| **hs1** | **Homo sapiens** | **human** | **man** | **9606** | **Mammalia; Theria; Eut** | **GCA_009914755.4** | **NCBI** | **T2T-CHM13v2.0** | **Complete Genom** | **24.01.22** | **T2T Consortium** | **150617247** | **150617247** |
| hg38 | Homo sapiens | human | man | 9606 | Mammalia; Theria; Euth | GCF_000001405.38 | NCBI | GRCh38.p12 | Chromosome | 21.12.17 | Genome Reference Consort | 56413054 | 59364414 |
| HLhooLeu1 | Hoolock leuconedys | eastern hoolock gibbon | Hoolock hoolock le | 593543 | Mammalia; Theria; Euth | GCA_023748175.1 | NCBI | ASM2374817v1 | Scaffold | 16.06.22 | BGI-Shenzhen | 22338800 | 22338800 |
| HLhyaHya1 | Hyaena hyaena | striped hyena | | 95912 | Mammalia; Theria; Euth | GCA_003009895.1 | NCBI | ASM300989v1 | Scaffold | 19.03.18 | Potsdam University | 311202 | 2001327 |
| HLhydHyd1 | Hydrochoerus hydrochaeris | capybara | carpincho,Hydrocha | 10149 | Mammalia; Theria; Euth | GCA_004027455.1 | NCBI | HydHyd_v1_BIUU | Scaffold | 16.01.19 | Broad Institute | 148451 | 202224 |
| HLhydHyd2 | Hydrochoerus hydrochaeris | capybara | Hydrochaerus hydr | 10149 | Mammalia; Theria; Euth | DNA Zoo Consortium | DNA Zoo Consortium | | | 11.04.21 | | 78219 | 71052467 |
| HLhydGig1 | Hydrodamalis gigas | Stellers sea cow | | 63631 | Mammalia; Theria; Euth | GCA_013391785.1 | NCBI | H_Gigas_1.0 | Scaffold | 08.07.20 | National Research Center K | 1345 | 1430 |
| HLhydChr1 | Hydromys chrysogaster | Golden-bellied water rat | | 160448 | Mammalia; Theria; Euth | DNA Zoo Consortium | DNA Zoo Consortium | | | 13.10.24 | | 29611 | 71396319 |
| HLhydIne1 | Hydropotes inermis | Chinese water deer | | 9883 | Mammalia; Theria; Euth | GCA_006459105.1 | NCBI | NPU_HINE_1.0 | Scaffold | 25.06.19 | Northwestern Polytechnical | 131446 | 13818975 |
| HLhydLept1 | Hydrurga leptonyx | Leopard seal | Phoca leptonyx | 29086 | Mammalia; Theria; Euth | GCA_050320145.1 | NCBI | ASM5032014v1 | Scaffold | 12.05.25 | Hampton University | 99454515 | 99454515 |
| HLhylAgi1 | Hylobates agilis | agile gibbon | | 9579 | Mammalia; Theria; Euth | DNA Zoo Consortium | DNA Zoo Consortium | | | 13.07.22 | | 35216 | 93981261 |
| HLhylMol2 | Hylobates moloch | silvery gibbon | | 81572 | Mammalia; Theria; Euth | GCA_009828535.2 | NCBI | HMol_V2 | Scaffold | 13.02.20 | University of California, Sant | 265822 | 125196221 |
| HLhylPil1 | Hylobates pileatus | pileated gibbon | | 9589 | Mammalia; Theria; Euth | GCA_021498465.1 | NCBI | ASM2149846v1 | Chromosome | 19.01.22 | BGI-Shenzhen | 17385161 | 131825309 |
| HLhypAmp2 | Hyperoodon ampullatus | northern bottlenose whale | Balaena ampullata | 48744 | Mammalia; Theria; Euth | GCA_949752795.1 | NCBI | mHypAmp2.1 | Chromosome | 08.04.23 | WELLCOME SANGER INST | 3126546 | 117448692 |
| HLhypMon1 | Hypsignathus monstrosus | Hammer-headed fruit bat | | 448084 | Mammalia; Theria; Euth | GCA_985612075.1 | Bat1K 21 Families project; Morales et al. Nature 2026 | | | 19.08.24 | | 34580935 | 110205614 |
| HLhysBra1 | Hystrix brachyura | Malayan porcupine | 1758,Hystrix brachy | 143286 | Mammalia; Theria; Euth | GCA_016801275.1 | NCBI | DSBC_Hbra_1.0 | Scaffold | 02.02.21 | DNA Stories Bioinformatics | 29439 | 2980431 |
| HLhysCri1 | Hystrix cristata | crested porcupine | | 10137 | Mammalia; Theria; Euth | GCA_004026905.1 | NCBI | HysCri_v1_BIUU | Scaffold | 16.01.19 | Broad Institute | 57102 | 64768 |
| HLiaxIox1 | Ia io | Great evening bat | | 360967 | Mammalia; Theria; Euth | GCA_025583905.1 | NCBI | NENU_Iio_1.0 | Scaffold | 05.10.22 | Northeast Normal University | 62415887 | 105833403 |
| HLiaxIox2A | Ia io | Great evening bat | | 360967 | Mammalia; Theria; Euth | GCA_054824925.1 | NCBI | mIaxIox2.hap1 | Chromosome | 29.01.26 | Bat1K Project | 22958249 | 100437821 |
| HLictTri2 | Ictidomys tridecemlineatus | thirteen-lined ground squirrel | Spermophilus tridec | 43179 | Mammalia; Theria; Euth | GCF_016881025.1 | NCBI | HiC_Itri_2 | Chromosome | 17.02.21 | Stanford University School o | 44127 | 193221680 |
| HLictTrid4A | Ictidomys tridecemlineatus | Thirteen-lined ground squirrel | Spermophilus tridec | 43179 | Mammalia; Theria; Euth | GCA_052094955.1 | NCBI | mIctTri1.hap1 | Chromosome | 18.08.25 | Vertebrate Genomes Project | 10558370 | 157082519 |
| HLictTrid4B | Ictidomys tridecemlineatus | Thirteen-lined ground squirrel | Sciurus tridecemlin | 43179 | Mammalia; Theria; Euth | GCA_052094965.1 | NCBI | mIctTri1.hap2 | Chromosome | 18.08.25 | Vertebrate Genomes Project | 13926175 | 185360950 |
| HLindInd1 | Indri indri | Indri | | 34827 | Mammalia; Theria; Euth | GCA_004363605.1 | NCBI | IndInd_v1_BIUU | Scaffold | 22.03.19 | Broad Institute | 26447 | 28620 |
| HLiniGeo2A | Inia geoffrensis | Boutu | Amazon dolphin,bo | 9725 | Mammalia; Theria; Euth | GCA_036417435.1 | NCBI | mIniGeo1.hap1 | Chromosome | 06.02.24 | Cetaceans Genome Project | 40892022 | 117431308 |
| HLiniGeo2B | Inia geoffrensis | Boutu | Amazon dolphin,pin | 9725 | Mammalia; Theria; Euth | GCA_036417475.1 | NCBI | mIniGeo1.hap2 | Chromosome | 06.02.24 | Cetaceans Genome Project | 41942625 | 109672245 |
| HLjacJac2 | Jaculus jaculus | lesser Egyptian jerboa | | 51337 | Mammalia; Theria; Euth | GCA_020740685.1 | NCBI, VGP | | | 07.11.21 | | 22593140 | 158244790 |
| HLkerHar1 | Kerivoula hardwickii | Hardwickes woolly bat | Vespertilio hardwic | 155035 | Mammalia; Theria; Euth | Sciencedb https://doi.org | Sciencedb https://doi.org/10.57760/sciencedb.11285 | | | 25.12.24 | | 50497 | 2880418 |
| HLkobEll1 | Kobus ellipsiprymnus | waterbuck | | 9962 | Mammalia; Theria; Euth | GCA_006410655.1 | NCBI | DFW | Scaffold | 24.06.19 | Northwestern Polytechnical | 26169 | 779552 |
| HLkobLecLec1 | Kobus leche leche | lechwe | | 91880 | Mammalia; Theria; Euth | GCA_014926565.1 | NCBI | Klec_v1.0 | Scaffold | 23.10.20 | Kunming Institute of Zoology | 66923 | 3233651 |
| HLkogBre3 | Kogia breviceps | pygmy sperm whale | Physeter breviceps | 27615 | Mammalia; Theria; Euth | GCF_026419965.1 | NCBI | mKogBre1 haplotype 1 | Chromosome | 27.11.22 | Vertebrate Genomes Project | 42780423 | 122394096 |
| HLkogSim1 | Kogia sima | dwarf sperm whale | Kogia simus | 9752 | Mammalia; Theria; Euth | CNGB Sequence Archiv | CNGB Sequence Archive | | | 16.10.21 | | 79492 | 26525949 |
| HLlagAlb1 | Lagenorhynchus albirostris | white-beaked dolphin | | 27610 | Mammalia; Theria; Euth | GCF_949774975.1 | NCBI | mLagAlb1.1 | Chromosome | 08.04.23 | WELLCOME SANGER INST | 3398034 | 110721866 |
| HLlagHir1 | Lagorchestes hirsutus | rufous hare-wallaby | | 65632 | Mammalia; Theria; Meta | GCA_028533205.1 | DNA Zoo Consortium | | | 13.07.22 | | 56982 | 401333761 |
| HLlagMax1 | Lagostomus maximus | plains viscacha | Dipus maximus | 10154 | Mammalia; Theria; Euth | DNA Zoo Consortium | DNA Zoo Consortium | | | 11.10.24 | | 104209 | 71796155 |
| HLlagLag1 | Lagothrix lagotricha | Brown woolly monkey | Humboldt's woolly | 9519 | Mammalia; Theria; Euth | GCA_963574225.1 | NCBI | PGDP_LagLag | Scaffold | 31.10.23 | IBE(CSIC-UNIVERSITAT PO | 71029 | 71029 |
| HLlamGla1 | Lama glama | llama | Lama guanicoe gla | 9844 | Mammalia; Theria; Euth | DNA Zoo Consortium | DNA Zoo Consortium | | | 01.08.20 | | 92440 | 57409894 |
| HLlamGlaCha1 | Lama glama chaku | llama | Camelus glama,La | 273914 | Mammalia; Theria; Euth | GCA_013239585.1 | NCBI | ASM1323958v1 | Scaffold | 02.06.20 | Shanxi Agricultural Universit | 111519 | 3269186 |
| HLlamGuaCac1 | Lama guanicoe cacsilensis | guanaco | Lama guanicoe gua | 273908 | Mammalia; Theria; Euth | GCA_013239625.1 | NCBI | ASM1323962v1 | Scaffold | 02.06.20 | Shanxi Agricultural Universit | 343812 | 14786206 |
| HLlasBran1 | Lasiopodomys brandtii | Brandts vole | Microtus (Lasiopod | 407171 | Mammalia; Theria; Euth | GCA_052819205.1 | NCBI | ASM5281920v1 | Scaffold | 24.09.25 | Zhengzhou University | 242526 | 672141 |
| HLlasMand1 | Lasiopodomys mandarinus | Mandarin vole | Arvicola mandarinu | 399234 | Mammalia; Theria; Euth | GCA_052819315.1 | NCBI | ASM5281931v1 | Scaffold | 24.09.25 | Zhengzhou University | 94995 | 6145773 |
| HLlasBor1 | Lasiurus borealis | red bat | | 258930 | Mammalia; Theria; Euth | GCA_004026805.1 | NCBI | LasBor_v1_BIUU | Scaffold | 16.01.19 | Broad Institute | 35165 | 38543 |
| HLaeoCin1 | Lasiurus cinereus | hoary bat | North American hoa | 257879 | Mammalia; Theria; Euth | GCA_011751065.1 | NCBI | L.cinereus_Cryan_1219_p1. | Scaffold | 25.03.20 | United States Geological Su | 120638 | 35075546 |
| HLlasEga1A | Lasiurus ega | Southern yellow bat | Dasypterus ega,Ny | 258928 | Mammalia; Theria; Euth | GCA_058971415.1 | Bat1K 21 Families project; Morales et al. Nature 2026 | | | 01.09.24 | | 48423497 | 134088245 |

### Supplementary Table 7: Mammalian genomes aligned to the human, mouse, rat, naked mole rat, and Masai giraffe T2T assemblies.

Reference species are in bold.

| Assembly name | Species | Common name | Other species names | Species Taxonomy ID | Taxonomic Lineage | NCBI accession | Source of assembly | NCBI assembly name | NCBI assembly status | Submission date | Submitter organization | contig N50 (bp) | scaffold N50 (bp) |
|---|---|---|---|---|---|---|---|---|---|---|---|---|---|
| HLlemLemm1 | Lemmus lemmus | Norway lemming | Mus lemmus | 79949 | Mammalia; Theria; Euth | GCA_964027135.1 | NCBI | Lemmus_lemmus_n_2024_0 | Scaffold | 22.11.25 | NBIS (National Bioinformatic | 51466831 | 104595323 |
| HLlemCat1 | Lemur catta | Ring-tailed lemur | | 9447 | Mammalia; Theria; Euth | GCA_004024665.1 | NCBI | LemCat_v1_BIUU | Scaffold | 15.01.19 | Broad Institute | 158439 | 215715 |
| HLlemCat2 | Lemur catta | Ring-tailed lemur | | 9447 | Mammalia; Theria; Euth | GCF_020740605.2 | NCBI | mLemCat1.pri | Chromosome | 04.11.21 | Vertebrate Genomes Project | 32529614 | 102162704 |
| HLleoFusc1 | Leontocebus fuscicollis | Brown-headed tamarin | Saguinus fuscicollis | 9487 | Mammalia; Theria; Euth | GCA_963575285.1 | NCBI | PGDP_LeoFus | Scaffold | 03.11.23 | IBE(CSIC-UNIVERSITAT PO | 28038 | 28049 |
| HLleoChr1 | Leontopithecus chrysomelas | golden-headed lion tamarin | Leontopithecus ros | 57374 | Mammalia; Theria; Euth | DNA Zoo Consortium | DNA Zoo Consortium | | | 05.05.23 | | 47635 | 117770500 |
| HLleoRos1 | Leontopithecus rosalia | golden lion tamarin | Leontopithecus ros | 30588 | Mammalia; Theria; Euth | DNA Zoo Consortium | DNA Zoo Consortium | | | 13.07.22 | | 55332 | 121128971 |
| HLleoRosa2A | Leontopithecus rosalia | Golden lion tamarin | Leontopithecus ros | 30588 | Mammalia; Theria; Euth | GCA_054824895.1 | NCBI | mLeoRos1.hap1 | Chromosome | 29.01.26 | Vertebrate Genomes Project | 54097536 | 144012852 |
| HLleoGeof1 | Leopardus geoffroyi | Geoffroys cat | Felis geoffroyi,Onci | 46844 | Mammalia; Theria; Euth | GCF_018350155.1 | NCBI | O.geoffroyi_Oge1_pat1.0 | Chromosome | 13.05.21 | Texas A&M University | 104474415 | 152606360 |
| HLleoPardAlb1 | Leopardus pardalis albescens | Ocelot | Felis pardalis,Felis | 1051137 | Mammalia; Theria; Euth | GCA_058742865.1 | NCBI | TAMU_Opar_alb_1.0 | Chromosome | 30.06.26 | Texas A&M University | 84057778 | 154776197 |
| HLleoTig1 | Leopardus tigrinus | little spotted cat | Felis tigrinus,Felis t | 46842 | Mammalia; Theria; Euth | DNA Zoo Consortium | DNA Zoo Consortium | | | 10.10.24 | | 35353 | 135699945 |
| HLlepServ1 | Leptailurus serval | Serval | Profelis serval,Felis | 61405 | Mammalia; Theria; Euth | GCA_056512435.1 | NCBI | TAMU_L.serval_SxD256_v1 | Chromosome | 01.04.26 | Texas A&M University | 112248064 | 147503762 |
| HLlepWed2 | Leptonychotes weddellii | Weddell seal | Leptonychotes wed | 9713 | Mammalia; Theria; Euth | DNA Zoo Consortium | DNA Zoo Consortium | | | 27.08.22 | | 46355 | 131171632 |
| HLlepYer1 | Leptonycteris yerbabuenae | Lesser long-nosed bat | Leptonycteris curas | 700936 | Mammalia; Theria; Euth | GIGADB | GIGADB | | | 05.07.20 | | 37711 | 14735151 |
| HLlepYer2A | Leptonycteris yerbabuenae | Lesser long-nosed bat | Leptonycteris curas | 700936 | Mammalia; Theria; Euth | GCA_987541675.1 | Bat1K 21 Families project; Morales et al. Nature 2026 | | | 28.07.22 | | 46270874 | 166812279 |
| HLlepYer2B | Leptonycteris yerbabuenae | Lesser long-nosed bat | Leptonycteris curas | 700936 | Mammalia; Theria; Euth | GCA_988285765.1 | Bat1K 21 Families project; Morales et al. Nature 2026 | | | 28.07.22 | | 42700359 | 174113870 |
| HLlepAme1 | Lepus americanus | snowshoe hare | | 48086 | Mammalia; Theria; Euth | GCA_004026855.1 | NCBI | LepAme_v1_BIUU | Scaffold | 16.01.19 | Broad Institute | 15057 | 16725 |
| HLlepAmer2 | Lepus americanus | Snowshoe hare | | 48086 | Mammalia; Theria; Euth | GCA_055471105.1 | NCBI | ASM5547110v1 | Chromosome | 24.02.26 | Texas A&M University | 52566763 | 131013113 |
| HLlepCap1 | Lepus capensis | Brown hare | Cape hare | 9981 | Mammalia; Theria; Euth | GCA_042027585.1 | NCBI | NW_LepCap_1.0 | Chromosome | 19.09.24 | Northwest A & F University | 30546000 | 124437717 |
| HLlepCast1 | Lepus castroviejoi | Broom Hare | | 187398 | Mammalia; Theria; Euth | GCA_978442995.1 | NCBI | mLepCas1.Hap1.1 | Chromosome | 10.02.26 | University of Florence | 58008274 | 137255412 |
| HLlepEur1 | Lepus europaeus | European hare | Lepus capensis eu | 9983 | Mammalia; Theria; Euth | GCF_033115175.1 | NCBI | mLepTim1.pri | Chromosome | 31.10.23 | University of Eastern Finland | 43409466 | 125776599 |
| HLlepOio1 | Lepus oiostolus | Woolly hare | | 112018 | Mammalia; Theria; Euth | GCA_036325905.1 | NCBI | CXZ | Chromosome | 05.02.24 | Qinghai University | 58464897 | 137608147 |
| HLlepTim1 | Lepus timidus | Mountain hare | Lepus tanaiticus | 62621 | Mammalia; Theria; Euth | GCA_009760805.1 | NCBI | CIBIO-ISEM_LeTim_1.1 | Chromosome | 17.12.19 | CIBIO | 18458 | 116271063 |
| HLlepTimi2 | Lepus timidus | Mountain hare | Lepus tanaiticus | 62621 | Mammalia; Theria; Euth | GCA_040893245.2 | NCBI | mLepTim1.1_pri | Chromosome | 26.07.24 | University of Eastern Finland | 4885811 | 125755317 |
| HLlepTola1 | Lepus tolai | Tolai hare | Lepus capensis tola | 283924 | Mammalia; Theria; Euth | GCA_051942805.1 | NCBI | ASM5194280v1 | Chromosome | 12.08.25 | Institute of Zoology, Chinese | 134987039 | 134987039 |
| HLlepTow1 | Lepus townsendii | White-tailed jackrabbit | | 63225 | Mammalia; Theria; Euth | GCA_029532125.1 | NCBI | Ltowsendii_DMNS18807_Pr | Scaffold | 31.03.23 | CIBIO, University of Porto | 98462 | 46990746 |
| HLlepYar1 | Lepus yarkandensis | Yarkand hare | | 301146 | Mammalia; Theria; Euth | GCA_047496845.1 | NCBI | LepYark_1.0 | Complete Genome | 06.02.25 | xinjiang university | 126863262 | 126863262 |
| HLlesInca1A | Lestoros inca | Incan shrew opossum | Orolestes inca | 42731 | Mammalia; Theria; Meta | GCA_054644205.1 | NCBI | mLesInc1.hap1 | Chromosome | 22.01.26 | Vertebrate Genomes Project | 11940304 | 853182845 |
| HLlagAcu1 | Leucopleurus acutus | Atlantic white-sided dolphin | Lagenorhynchus ac | 90246 | Mammalia; Theria; Euth | DNA Zoo Consortium | DNA Zoo Consortium | | | 15.07.21 | | 86182 | 103333746 |
| HLlagAcu2A | Leucopleurus acutus | Atlantic white-sided dolphin | Lagenorhynchus ac | 90246 | Mammalia; Theria; Euth | GCA_964270905.1 | NCBI | mLagAcu1.hap1.1 | Chromosome | 29.09.24 | WELLCOME SANGER INST | 3493168 | 109653882 |
| HLlagAcu2B | Leucopleurus acutus | Atlantic white-sided dolphin | Lagenorhynchus ac | 90246 | Mammalia; Theria; Euth | GCA_964270935.1 | NCBI | mLagAcu1.hap2.1 | Scaffold | 30.09.24 | WELLCOME SANGER INST | 3587343 | 105937634 |
| HLlioSpu1A | Lionycteris spurrelli | chestnut long-tongued bat | | 148090 | Mammalia; Theria; Euth | GCA_985607405.1 | Bat1K 21 Families project; Morales et al. Nature 2026 | | | 01.11.23 | | 87943974 | 183332052 |
| HLlioSpu1B | Lionycteris spurrelli | chestnut long-tongued bat | | 148090 | Mammalia; Theria; Euth | GCA_985607405.1 | Bat1K 21 Families project; Morales et al. Nature 2026 | | | 01.11.23 | | 87227697 | 180786363 |
| lipVex1 | Lipotes vexillifer | Yangtze River dolphin | baiji | 118797 | Mammalia; Theria; Euth | GCF_000442215.1 | NCBI | Lipotes_vexillifer_v1 | Scaffold | 31.07.13 | BGI | 31902 | 2419148 |
| HLlitWal2 | Litocranius walleri | gerenuk | | 69311 | Mammalia; Theria; Euth | DNA Zoo Consortium | DNA Zoo Consortium | | | 11.04.21 | | 59467 | 100165937 |
| HLlobCarc1 | Lobodon carcinophaga | Crabeater seal | Phoca carcinophag | 101849 | Mammalia; Theria; Euth | GCA_062061813.1 | NCBI | LobCar_v1 | Contig | 26.10.26 | Grant IDs 497640428, 42411 | 99142401 | 99142401 |
| HLlonInu1A | Lonchorhina inusitata | Uncommon sword-nosed bat | | 409030 | Mammalia; Theria; Euth | GCA_985607295.1 | Bat1K 21 Families project; Morales et al. Nature 2026 | | | 05.01.24 | | 39339052 | 164421262 |
| HLlonInu1B | Lonchorhina inusitata | Uncommon sword-nosed bat | | 409030 | Mammalia; Theria; Euth | GCA_988285705.1 | Bat1K 21 Families project; Morales et al. Nature 2026 | | | 08.01.24 | | 38843474 | 173137806 |
| HLlonCan1 | Lontra canadensis | Northern American river otter | Lutra canadensis,ri | 76717 | Mammalia; Theria; Euth | GCA_010015895.1 | NCBI | GSC_riverotter_1.0 | Scaffold | 27.01.20 | Canada's Genomic Enterpris | 691969 | 18460785 |
| HLlopImh1 | Lophiomys imhausi | crested rat | | 248799 | Mammalia; Theria; Euth | GCA_907164525.1 | NCBI | mLopImh1.curated_primary_ | Scaffold | 03.06.21 | WELLCOME TRUST SANG | 35791 | 6438253 |
| HLlopAte1 | Lophocebus aterrimus | Black crested mangabey | Cercopithecus ater | 75566 | Mammalia; Theria; Euth | GCA_023783235.1 | NCBI | ASM2378323v1 | Contig | 17.06.22 | BGI-Shenzhen | 6802059 | 6802059 |
| HLlopEvot1A | Lophostoma evote | Davis round-eared bat | Lophostoma evotis | 3370176 | Mammalia; Theria; Euth | GCA_051307075.1 | NCBI | mLopEvo1.hap1 | Chromosome | 14.07.25 | Bat1K Project | 53008647 | 175755209 |
| HLlopEvot1B | Lophostoma evote | Davis round-eared bat | Tonatia evotis,Loph | 3370176 | Mammalia; Theria; Euth | GCA_051307065.1 | NCBI | mLopEvo1.hap2 | Chromosome | 14.07.25 | Bat1K Project | 60976938 | 172574066 |
| HLlorTar1 | Loris tardigradus | slender loris | | 9468 | Mammalia; Theria; Euth | GCA_023783135.1 | NCBI | ASM2378313v1 | Contig | 17.06.22 | BGI-Shenzhen | 7727436 | 7727436 |
| HLloxAfr5A | Loxodonta africana | African savanna elephant | African bush elepha | 9785 | Mammalia; Theria; Euth | GCA_030014295.1 | NCBI | mLoxAfr1.hap2 | Chromosome | 16.05.23 | Vertebrate Genomes Project | 82653632 | 119600562 |
| HLloxAfr5B | Loxodonta africana | African savanna elephant | Elephas africanus,A | 9785 | Mammalia; Theria; Euth | GCA_030020305.1 | NCBI | mLoxAfr1.hap1 | Scaffold | 15.05.23 | Vertebrate Genomes Project | 75907863 | 116142568 |
| HLlutLut1 | Lutra lutra | Eurasian river otter | European river otte | 9657 | Mammalia; Theria; Euth | GCA_902655055.1 | NCBI | mLutLut1.1 | Chromosome | 11.01.20 | SC | 30403456 | 149004807 |
| HLlycPic3 | Lycaon pictus | African hunting dog | ornate wolf,painted | 9622 | Mammalia; Theria; Euth | DNA Zoo Consortium | DNA Zoo Consortium | | | 12.07.20 | | 97659 | 62683413 |
| HLlycPict4A | Lycaon pictus | African hunting dog | painted hunting dog | 9622 | Mammalia; Theria; Euth | GCA_040955705.1 | NCBI | LycPic1.final.hap2 | Chromosome | 01.08.24 | University of Copenhagen | 39426608 | 64477381 |
| HLlycPict4B | Lycaon pictus | African hunting dog | African wild dog,pa | 9622 | Mammalia; Theria; Euth | GCA_040955645.1 | NCBI | LycPic1.final.hap1 | Chromosome | 01.08.24 | University of Copenhagen | 42609000 | 64347589 |
| HLlynCan1 | Lynx canadensis | Canada lynx | Felis canadensis | 61383 | Mammalia; Theria; Euth | GCA_007474595.1 | NCBI | mLynCan4_v1.p | Chromosome | 26.07.19 | Vertebrate Genomes Project | 7503561 | 146106016 |
| HLlynCana2 | Lynx canadensis | Canada lynx | Felis canadensis | 61383 | Mammalia; Theria; Euth | GCF_007474595.2 | NCBI | mLynCan4.pri.v2 | Chromosome | 14.07.20 | Vertebrate Genomes Project | 7503561 | 147275701 |
| HLlynPar1 | Lynx pardinus | Spanish lynx | Felis pardina | 191816 | Mammalia; Theria; Euth | GCA_900661375.1 | NCBI | LYPA1.0 | Scaffold | 28.03.19 | CNAG | 99542 | 1519745 |
| HLlynRuf1 | Lynx rufus | bobcat | Felis rufus | 61384 | Mammalia; Theria; Euth | GCA_022079265.1 | NCBI | mLynRuf1.p | Scaffold | 08.02.22 | UCLA | 66217191 | 142134035 |
| HLmegLyr2 | Lyroderma lyra | Indian false vampire | Megaderma lyra, gr | 3371112 | Mammalia; Theria; Euth | GCA_004026885.1 | NCBI | MegLyr_v1_BIUU | Scaffold | 16.01.19 | Broad Institute | 71674 | 96489 |
| HLlyrLyr4 | Lyroderma lyra | Indian false vampire | Megaderma lyra,gr | 3371112 | Mammalia; Theria; Euth | https://ngdc.cncb.ac.cn/ | https://ngdc.cncb.ac.cn/gwh/Assembly/86075/show | | | 23.02.25 | | 24518538 | 94708092 |
| HLmacArc1 | Macaca arctoides | stump-tailed macaque | bear macaque | 9540 | Mammalia; Theria; Euth | GCA_021188215.1 | NCBI | Marc_1.0 | Scaffold | 15.12.21 | Sichuan University | 72158 | 2128367 |
| HLmacAss1 | Macaca assamensis | Assam macaque | Macaca assamense | 9551 | Mammalia; Theria; Euth | GCA_023783095.1 | NCBI | ASM2378309v1 | Contig | 17.06.22 | BGI-Shenzhen | 27348716 | 27348716 |
| HLmacCyc1 | Macaca cyclopis | Taiwan macaque | | 78449 | Mammalia; Theria; Euth | GCA_026956025.1 | NCBI | MCyc01 | Chromosome | 19.12.22 | Academia Sinica | 7139826 | 152979943 |
| HLmacFas7 | Macaca fascicularis | crab-eating macaque | cynomolgus macaq | 9541 | Mammalia; Theria; Euth | GCF_012559485.2 | NCBI | MFA1912RKSv2 | Chromosome | 26.10.21 | Keio University / RIKEN | 26251577 | 149803873 |

### Supplementary Table 7: Mammalian genomes aligned to the human, mouse, rat, naked mole rat, and Masai giraffe T2T assemblies.

Reference species are in bold.

| Assembly name | Species | Common name | Other species names | Species Taxonomy ID | Taxonomic Lineage | NCBI accession | Source of assembly | NCBI assembly name | NCBI assembly status | Submission date | Submitter organization | contig N50 (bp) | scaffold N50 (bp) |
|---|---|---|---|---|---|---|---|---|---|---|---|---|---|
| HLmacFas8 | Macaca fascicularis | Crab-eating macaque | long-tailed macaqu | 9541 | Mammalia; Theria; Euth | GCF_037993035.1 | NCBI | T2T-MFA8v1.0 | Complete Genome | 05.04.24 | Shanghai Jiao Tong Univers | 162126771 | 162126771 |
| HLmacFus1 | Macaca fuscata | Japanese macaque | Japanese monkeys | 9542 | Mammalia; Theria; Euth | DNA Zoo Consortium | DNA Zoo Consortium | | | 07.09.20 | | 87996 | 149352196 |
| HLmacMula11 | Macaca mulatta | Rhesus monkey | Cercopithecus mula | 9544 | Mammalia; Theria; Euth | GCF_049350105.2 | NCBI | T2T-MMU8v2.0 | Complete Genome | 24.07.25 | Shanghai Jiao Tong Univers | 162285572 | 162285572 |
| rheMac10 | Macaca mulatta | Rhesus monkey | rhesus monkeys,rh | 9544 | Mammalia; Theria; Euth | GCF_003339765.1 | NCBI | Mmul_10 | Chromosome | 13.02.19 | The Genome Institute at Wa | 46608966 | 82346004 |
| HLmacNeme2A | Macaca nemestrina | Pig-tailed macaque | Simia nemestrina,p | 9545 | Mammalia; Theria; Euth | GCF_043159975.1 | NCBI | mMacNem.hap1 | Chromosome | 15.10.24 | Vertebrate Genomes Project | 40835442 | 154799650 |
| macNem1 | Macaca nemestrina | pig-tailed macaque | pigtail macaque,pig | 9545 | Mammalia; Theria; Euth | GCF_000956065.1 | NCBI | Mnem_1.0 | Scaffold | 19.03.15 | Baylor College of Medicine | 106897 | 15219753 |
| HLmacNir1 | Macaca nigra | Celebes crested macaque | | 54600 | Mammalia; Theria; Euth | GCA_928851695.1 | NCBI | mMacNir1.1 | Scaffold | 09.02.22 | IBE (Institut de Biologia Evo | 60712129 | 60712129 |
| HLmacSil1 | Macaca silenus | liontail macaque | | 54601 | Mammalia; Theria; Euth | GCA_023807365.1 | NCBI | ASM2380736v1 | Contig | 20.06.22 | BGI-Shenzhen | 25691658 | 25691658 |
| HLmacThiThi1 | Macaca thibetana thibetana | Pere Davids macaque | | 257877 | Mammalia; Theria; Euth | GCF_024542745.1 | NCBI | ASM2454274v1 | Chromosome | 09.08.22 | Sichuan university | 48622411 | 150623419 |
| HLmacGiga1 | Macroderma gigas | Australian ghost bat | Megaderma gigas,A | 9411 | Mammalia; Theria; Euth | GCA_055471755.1 | NCBI | mMacGig1.2_20250303 | Scaffold | 24.02.26 | The University of Sydney | 37658598 | 100011104 |
| HLmacSob1 | Macroglossus sobrinus | Long-tongued fruit bat | | 326083 | Mammalia; Theria; Euth | GCA_004027375.1 | NCBI | MacSob_v1_BIUU | Scaffold | 16.01.19 | Broad Institute | 338389 | 453401 |
| HLmacMac1A | Macrophyllum macrophyllum | long-legged bat | Phyllostoma macro | 148062 | Mammalia; Theria; Euth | GCA_985616795.1 | Bat1K 21 Families project; Morales et al. Nature 2026 | | | 08.02.24 | | 64451728 | 165616158 |
| HLmacMac1B | Macrophyllum macrophyllum | long-legged bat | Phyllostoma macro | 148062 | Mammalia; Theria; Euth | GCA_988285585.1 | Bat1K 21 Families project; Morales et al. Nature 2026 | | | 02.02.24 | | 69693038 | 174240259 |
| HLmacFul1 | Macropus fuliginosus | western gray kangaroo | | 9316 | Mammalia; Theria; Meta | GCA_028583105.1 | DNA Zoo Consortium | | | 15.09.20 | | 29932 | 341276260 |
| HLmacGig1 | Macropus giganteus | eastern gray kangaroo | | 9317 | Mammalia; Theria; Meta | GCA_028627215.1 | DNA Zoo Consortium | | | 04.09.20 | | 41233 | 392871110 |
| HLmacLag1 | Macrotis lagotis | Bilby | Perameles lagotis | 92651 | Mammalia; Theria; Meta | GCF_037893015.1 | NCBI | bilby.v1.9.chrom.fasta | Chromosome | 04.04.24 | The University of Sydney | 1227456 | 343853051 |
| HLmacCal1 | Macrotus californicus | California big-eared bat | California leaf-nose | 9419 | Mammalia; Theria; Euth | GCA_007922815.1 | NCBI | MacCal_v1_BIUU | Scaffold | 08.08.19 | Broad Institute | 16386 | 16925 |
| HLmacWat1A | Macrotus waterhousii | Waterhouses leaf-nosed bat | Macrotus waterhou | 124750 | Mammalia; Theria; Euth | GCA_985607315.1 | Bat1K 21 Families project; Morales et al. Nature 2026 | | | 28.11.22 | | 85702778 | 106808056 |
| HLmacWat1B | Macrotus waterhousii | Waterhouses leaf-nosed bat | Macrotus waterhou | 124750 | Mammalia; Theria; Euth | GCA_988951925.1 | Bat1K 21 Families project; Morales et al. Nature 2026 | | | 28.11.22 | | 71234829 | 104336211 |
| HLmadKir1 | Madoqua kirkii | Kirks dik-dik | Madoqua kirki | 66434 | Mammalia; Theria; Euth | GCA_006408675.1 | NCBI | KDD | Scaffold | 24.06.19 | Northwestern Polytechnical | 27722 | 27730 |
| HLmanLeu2 | Mandrillus leucophaeus | drill | Papio leucophaeus | 9568 | Mammalia; Theria; Euth | GCA_023783495.1 | NCBI | ASM2378349v1 | Scaffold | 17.06.22 | BGI-Shenzhen | 149093 | 27319382 |
| HLmanSph2 | Mandrillus sphinx | mandrill | Papio sphinx | 9561 | Mammalia; Theria; Euth | DNA Zoo Consortium | DNA Zoo Consortium | | | 19.02.21 | | 20976 | 149088477 |
| HLmanSph3 | Mandrillus sphinx | mandrill | Papio sphinx | 9561 | Mammalia; Theria; Euth | GCA_023783085.1 | NCBI | ASM2378308v1 | Contig | 17.06.22 | BGI-Shenzhen | 20999372 | 20999372 |
| HLmanJav3 | Manis javanica | Malayan pangolin | Sunda pangolin,Jav | 9974 | Mammalia; Theria; Euth | GCA_024605085.1 | NCBI | ASM2460508v1 | Contig | 09.08.22 | Guangxi University | 15813259 | 15813259 |
| HLmanJava4 | Manis javanica | Malayan pangolin | Sunda pangolin,Jav | 9974 | Mammalia; Theria; Euth | GCF_040802235.1 | NCBI | MJ_LKY | Chromosome | 22.07.24 | Northeast Forestry Universit | 61244301 | 141798549 |
| HLmanPen4 | Manis pentadactyla | Chinese pangolin | | 143292 | Mammalia; Theria; Euth | GCF_030020395.1 | NCBI | mManPen7.hap1 | Chromosome | 23.05.23 | Vertebrate Genomes Project | 25547713 | 149551276 |
| HLmarFla1 | Marmota flaviventris | yellow-bellied marmot | | 93162 | Mammalia; Theria; Euth | GCA_003676075.2 | NCBI | GSC_YBM_2.0 | Scaffold | 24.05.19 | Canada's Genomic Enterpris | 143681 | 11407078 |
| HLmarFlav2A | Marmota flaviventris | Yellow-bellied marmot | Arctomys flavivente | 93162 | Mammalia; Theria; Euth | GCF_047511675.1 | NCBI | mMarFla1.hap1 | Chromosome | 10.02.25 | Vertebrate Genomes Project | 52587502 | 136846803 |
| HLmarFlav2B | Marmota flaviventris | Yellow-bellied marmot | Arctomys flavivente | 93162 | Mammalia; Theria; Euth | GCA_047512175.1 | NCBI | mMarFla1.hap2 | Chromosome | 10.02.25 | Vertebrate Genomes Project | 47537411 | 138730837 |
| HLmarHim1 | Marmota himalayana | Himalayan marmot | | 93163 | Mammalia; Theria; Euth | GCA_005280165.1 | NCBI | ASM528016v1 | Scaffold | 10.05.19 | Xian Jiaotong University Hea | 102162 | 1497034 |
| HLmarHima2 | Marmota himalayana | Himalayan marmot | Arctomys himalaya | 93163 | Mammalia; Theria; Euth | GCA_056512325.1 | NCBI | ASM5651232v1 | Chromosome | 01.04.26 | Central South University of F | 107925267 | 163488075 |
| HLmarMar1 | Marmota marmota marmota | Alpine marmot | European marmot | 9994 | Mammalia; Theria; Euth | GCA_001458135.1 | NCBI | marMar2.1 | Scaffold | 20.11.15 | MRC NATIONAL INSTITUTE | 66492 | 31340621 |
| HLmarMon3 | Marmota monax | woodchuck | woodchucks,ground | 9995 | Mammalia; Theria; Euth | GCA_021218885.1 | NCBI | Marmota_monax_Labrador1 | Scaffold | 15.12.21 | Hospital for Sick Children | 10671126 | 11523559 |
| HLmarVan1 | Marmota vancouverensis | Vancouver marmot | | 93167 | Mammalia; Theria; Euth | GCA_005458795.1 | NCBI | GSC_VIM_1.0 | Scaffold | 16.05.19 | Canada's Genomic Enterpris | 11502 | 1590947 |
| HLmarVanc2 | Marmota vancouverensis | Vancouver Island marmot | Vancouver marmot | 93167 | Mammalia; Theria; Euth | GCA_040207255.1 | NCBI | mMarVan1_p1.0 | Contig | 17.06.24 | Canada's national platform f | 66661095 | 66661095 |
| HLmarAmer4 | Martes americana | American marten | Mustela americanu | 9660 | Mammalia; Theria; Euth | GCA_057318585.1 | NCBI | mMarAme1_a1.1 | Scaffold | 06.05.26 | Canada's national platform f | 11361609 | 136734559 |
| HLmarFlav2 | Martes flavigula | Yellow-throated marten | | 74864 | Mammalia; Theria; Euth | GCA_029410595.1 | NCBI | ASM2941059v1 | Chromosome | 27.03.23 | Qufu Normal University | 68603938 | 143113826 |
| HLmarFlv1 | Martes flavigula | yellow-throated marten | | 74864 | Mammalia; Theria; Euth | DNA Zoo Consortium | DNA Zoo Consortium | | | 16.10.21 | | 141173 | 135435256 |
| HLmarFoi1 | Martes foina | beach marten | beech marten | 9659 | Mammalia; Theria; Euth | DNA Zoo Consortium | DNA Zoo Consortium | | | 13.07.22 | | 618789 | 144088726 |
| HLmarFoin2 | Martes foina | Beach marten | Mustela foina,beec | 9659 | Mammalia; Theria; Euth | GCA_964304585.1 | NCBI | mMarFoi2.1 | Chromosome | 06.11.24 | Centro Nacional de An√°lisis | 64160893 | 146036623 |
| HLmarMart2 | Martes martes | European pine marten | Mustela martes | 29065 | Mammalia; Theria; Euth | GCA_963455335.1 | NCBI | mMarMar1.1 | Chromosome | 20.09.23 | WELLCOME SANGER INST | 1599794 | 146289188 |
| HLmarMat1 | Martes martes | European pine marten | | 29065 | Mammalia; Theria; Euth | DNA Zoo Consortium | DNA Zoo Consortium | | | 14.07.22 | | 632693 | 144638580 |
| HLmarZib1 | Martes zibellina | sable | Mustela zibellina | 36722 | Mammalia; Theria; Euth | GCA_012583365.1 | NCBI | ASM1258336v1 | Scaffold | 20.04.20 | Novogene | 62196 | 5199373 |
| HLmasFus1 | Mastacomys fuscus | broad-toothed rat | Pseudomys fuscus | 337222 | Mammalia; Theria; Euth | DNA Zoo Consortium | DNA Zoo Consortium | | | 02.02.21 | | 371229 | 104439433 |
| HLmasCou1 | Mastomys coucha | southern multimammate mouse | Praomys coucha | 35658 | Mammalia; Theria; Euth | GCA_008632895.1 | NCBI | UCSF_Mcou_1 | Chromosome | 24.09.19 | University of California, San | 30483 | 118621203 |
| HLmasNat1 | Mastomys natalensis | African soft-furred rat | Praomys natalensis | 10112 | Mammalia; Theria; Euth | provided by Joe Prescot | provided by Joe Prescott | | | 21.04.21 | | 19425943 | 167074384 |
| HLmegSpa1 | Megaderma spasma | lesser false vampire bat | | 9414 | Mammalia; Theria; Euth | GCA_043880595.1 | NCBI, Bat1K | | | 23.12.21 | | 25520250 | 120949103 |
| HLmegNov2 | Megaptera novaeangliae | humpback whale | | 9773 | Mammalia; Theria; Euth | DNA Zoo Consortium | DNA Zoo Consortium | | | 28.12.21 | | 55183 | 94294397 |
| HLmegNova3 | Megaptera novaeangliae | Humpback whale | Balaena novaeang | 9773 | Mammalia; Theria; Euth | GCA_041834305.1 | NCBI | ASM4183430v1 | Chromosome | 09.09.24 | University of Colorado - Bou | 36344089 | 107416641 |
| HLmeeMel1 | Meles meles | Eurasian badger | | 9662 | Mammalia; Theria; Euth | GCA_922984935.1 | NCBI | mMelMel3.1 paternal haploty | Chromosome | 19.12.21 | WELLCOME SANGER INST | 75210923 | 132955750 |
| HLmelCap1 | Mellivora capensis | ratel | honey badger | 9664 | Mammalia; Theria; Euth | GCA_004024625.1 | NCBI | MelCap_v1_BIUU | Scaffold | 15.01.19 | Broad Institute | 50213 | 59143 |
| HLmelUrsiIno1 | Melursus ursinus inornatus | Sloth bear | Bradypus ursinus,M | 3844236 | Mammalia; Theria; Euth | GCA_060683725.1 | NCBI | mMelUrs1.0.pri | Chromosome | 27.08.26 | University of California, Sant | 44998826 | 72282200 |
| HLmepMeph1 | Mephitis mephitis | Striped skunk | Viverra mephitis | 30548 | Mammalia; Theria; Euth | GCA_055769545.1 | NCBI | M.mephitis_ASK9808_v1.0 | Scaffold | 10.03.26 | The Hospital for Sick Childre | 39934464 | 42172126 |
| HLmerPsa1 | Meriones psammophilus | Rodents | Gerbillus psammop | 2800508 | Mammalia; Theria; Euth | GCA_036365155.1 | NCBI | Mmer_1.1 | Scaffold | 05.02.24 | INSTITUTE OF ZOOLOGY, | 27799564 | 27799564 |
| HLmerUng2 | Meriones unguiculatus | Mongolian gerbil | Mongolian jird | 10047 | Mammalia; Theria; Euth | GCF_030254825.1 | NCBI | Bangor_MerUng_6.1 | Chromosome | 12.06.23 | Bangor University | 50173090 | 122584302 |
| HLmesAur3 | Mesocricetus auratus | golden hamster | Syrian hamsters,Go | 10036 | Mammalia; Theria; Euth | GCF_017639785.1 | NCBI | BCM_Maur_2.0 | Scaffold | 30.03.21 | Baylor College of Medicine H | 9471653 | 85184847 |
| HLmesAura4 | Mesocricetus auratus | Golden hamster | Syrian hamster,Syr | 10036 | Mammalia; Theria; Euth | GCA_056461545.1 | NCBI | ASM5646154v1 | Chromosome | 31.03.26 | The First Affiliated Hospital o | 35650180 | 114594012 |
| HLmesBid1 | Mesoplodon bidens | Sowerbys beaked whale | | 48745 | Mammalia; Theria; Euth | GCA_004027085.1 | NCBI | MesBid_v1_BIUU | Scaffold | 16.01.19 | Broad Institute | 28959 | 33532 |
| HLmesBid2A | Mesoplodon bidens | Sowerbys beaked whale | Physeter bidens | 48745 | Mammalia; Theria; Euth | GCA_964165515.1 | NCBI | mMesBid2.hap1.1 | Chromosome | 06.06.24 | WELLCOME SANGER INST | 3140665 | 107252728 |

### Supplementary Table 7: Mammalian genomes aligned to the human, mouse, rat, naked mole rat, and Masai giraffe T2T assemblies.

Reference species are in bold.

| Assembly name | Species | Common name | Other species names | Species Taxonomy ID | Taxonomic Lineage | NCBI accession | Source of assembly | NCBI assembly name | NCBI assembly status | Submission date | Submitter organization | contig N50 (bp) | scaffold N50 (bp) |
|---|---|---|---|---|---|---|---|---|---|---|---|---|---|
| HLmesBid2B | Mesoplodon bidens | Sowerbys beaked whale | Physeter bidens | 48745 | Mammalia; Theria; Euth | GCA_964148845.1 | NCBI | mMesBid2.hap2.1 | Chromosome | 06.06.24 | WELLCOME SANGER INST | 3262972 | 109547138 |
| HLmesDen2 | Mesoplodon densirostris | Blainvilles beaked whale | | 48708 | Mammalia; Theria; Euth | GCA_025265405.1 | NCBI | mMesDen1 primary haplotyp | Chromosome | 19.09.22 | Vertebrate Genomes Project | 48253041 | 125805690 |
| HLmesEur1 | Mesoplodon europaeus | Gervais beaked whale | Gervais's beaked w | 27616 | Mammalia; Theria; Euth | DNA Zoo Consortium | DNA Zoo Consortium | | | 12.04.21 | | 44561 | 90973712 |
| HLmesMir1A | Mesoplodon mirus | Trues beaked whale | | 52113 | Mammalia; Theria; Euth | GCA_964341445.1 | NCBI | mMesMir1.hap1.1 | Chromosome | 28.11.24 | WELLCOME SANGER INST | 3298322 | 115717908 |
| HLmesMir1B | Mesoplodon mirus | Trues beaked whale | | 52113 | Mammalia; Theria; Euth | GCA_964341485.1 | NCBI | mMesMir1.hap2.1 | Scaffold | 28.11.24 | WELLCOME SANGER INST | 3514308 | 107903203 |
| HLmesSte1 | Mesoplodon stejnegeri | Stejnegers beaked whale | | 52114 | Mammalia; Theria; Euth | DNA Zoo Consortium | DNA Zoo Consortium | | | 13.02.21 | | 31904 | 89064517 |
| HLmicGri1 | Microcebus griseorufus | Reddish-gray mouse lemur | | 143354 | Mammalia; Theria; Euth | GCA_008750995.1 | NCBI | Mgri_1.0 | Scaffold | 30.09.19 | Duke University | 16653 | 16816 |
| HLmicMit1 | Microcebus lehilahytsara | Mittermeiers mouse lemur | Microcebus mitterm | 236274 | Mammalia; Theria; Euth | GCA_008750955.1 | NCBI | Mmit_1.0 | Scaffold | 30.09.19 | Duke University | 15314 | 15314 |
| HLmicMuri4A | Microcebus murinus | Gray mouse lemur | grey mouse lemur | 30608 | Mammalia; Theria; Euth | GCF_040939455.1 | NCBI | M.murinus_Inina_mat1.0 | Chromosome | 05.06.25 | Stanford University | 102817952 | 105226355 |
| micMur3 | Microcebus murinus | gray mouse lemur | grey mouse lemur | 30608 | Mammalia; Theria; Euth | GCF_000165445.2 | NCBI | Mmur_3.0 | Chromosome | 06.02.17 | Baylor College of Medicine | 210702 | 108171978 |
| HLmicRav1 | Microcebus ravelobensis | Golden brown mouse lemur | | 122231 | Mammalia; Theria; Euth | GCA_008750975.1 | NCBI | Mrav_1.0 | Scaffold | 30.09.19 | Duke University | 21473 | 21495 |
| HLmicSpe31 | Microcebus sp. 3 GT-2019 | unclassified mouse lemur | | 2508170 | Mammalia; Theria; Euth | GCA_008750915.1 | NCBI | Mjon_1.0 | Scaffold | 30.09.19 | Duke University | 38130 | 38968 |
| HLmicTav1 | Microcebus tavaratra | Northern rufous mouse lemur | | 143351 | Mammalia; Theria; Euth | GCA_008750935.1 | NCBI | Mtav_1.0 | Scaffold | 30.09.19 | Duke University | 29527 | 30039 |
| HLmicMin1 | Micromys minutus | European harvest mouse | Micromyus pygmae | 13151 | Mammalia; Theria; Euth | GCA_963924665.1 | NCBI | mMicMin1.1 | Chromosome | 29.01.24 | WELLCOME SANGER INST | 1835000 | 59776753 |
| HLmicHir1 | Micronycteris hirsuta | hairy big-eared bat | | 148065 | Mammalia; Theria; Euth | GCA_004026765.1 | NCBI | MicHir_v1_BIUU | Scaffold | 16.01.19 | Broad Institute | 62961 | 68868 |
| HLmicMicr1A | Micronycteris microtis | Common big-eared bat | | 249008 | Mammalia; Theria; Euth | GCA_051107205.1 | NCBI | mMicMic1.hap1 | Chromosome | 26.06.25 | Bat1K Project | 59308170 | 134000379 |
| HLmicMicr1B | Micronycteris microtis | Common big-eared bat | | 249008 | Mammalia; Theria; Euth | GCA_051107335.1 | NCBI | mMicMic1.hap2 | Chromosome | 26.06.25 | Bat1K Project | 58593296 | 147818333 |
| HLmicAgr2 | Microtus agrestis | short-tailed field vole | field vole | 29092 | Mammalia; Theria; Euth | GCA_902806775.1 | NCBI | Field_vole_promethion_pilon | Contig | 28.02.20 | LIV | 2938971 | 2938971 |
| HLmicAgre3A | Microtus agrestis | Short-tailed field vole | field vole,Mus agre | 29092 | Mammalia; Theria; Euth | GCA_987114375.1 | NCBI | mMicAgr2.hap1.1 | Chromosome | 01.09.26 | WELLCOME SANGER INST | 13475000 | 96121408 |
| HLmicArv1 | Microtus arvalis | Common vole | | 47230 | Mammalia; Theria; Euth | GCA_007455615.1 | NCBI | ASM745561v1 | Scaffold | 25.07.19 | Groningen Institute for Evolu | 34797 | 52876 |
| HLmicCal1A | Microtus californicus | California vole | Arvicola californica | 100895 | Mammalia; Theria; Euth | GCA_028537955.1 | NCBI | mMicCal1.0.hap1 | Scaffold | 07.02.23 | UCLA | 49752295 | 83674487 |
| HLmicCal1B | Microtus californicus | California vole | Arvicola californica | 100895 | Mammalia; Theria; Euth | GCA_028537755.1 | NCBI | mMicCal1.0.hap2 | Scaffold | 07.02.23 | UCLA | 45668671 | 76329214 |
| HLmicMont1 | Microtus montanus | Montane vole | Arvicola montana | 88450 | Mammalia; Theria; Euth | GCA_020392405.1 | NCBI | ASM2039240v1 | Scaffold | 08.10.21 | The Ohio State University | 2896 | 2716299 |
| HLmicObs1 | Microtus obscurus | Altai voie | Hypudaeus obscur | 523745 | Mammalia; Theria; Euth | GCA_044665705.1 | NCBI | MicArv1.0 | Scaffold | 07.11.24 | University of Bern | 49201 | 186607134 |
| micOch1 | Microtus ochrogaster | prairie vole | prairie voles | 79684 | Mammalia; Theria; Euth | GCF_000317375.1 | NCBI | MicOch1.0 | Chromosome | 07.12.12 | Broad Institute | 21250 | 17270019 |
| HLmicOre1 | Microtus oregoni | creeping vole | | 111838 | Mammalia; Theria; Euth | GCF_018167655.1 | NCBI | Mior012 | Contig | 26.04.21 | Oklahoma State Universtiy | 34833828 | 34833828 |
| HLmicPen1A | Microtus pennsylvanicus | Meadow vole | Mus pennsylvanicu | 10058 | Mammalia; Theria; Euth | GCA_037038515.1 | NCBI | mMicPen1.hap1 | Chromosome | 06.03.24 | Vertebrate Genomes Project | 47175454 | 125308425 |
| HLmicPen1B | Microtus pennsylvanicus | Meadow vole | Mus pennsylvanicu | 10058 | Mammalia; Theria; Euth | GCA_037039175.1 | NCBI | mMicPen1.hap2 | Chromosome | 06.03.24 | Vertebrate Genomes Project | 63584353 | 118374433 |
| HLmicRicArv1 | Microtus richardsoni arvicoloid | water vole | Aulacomys arvicolo | 2821547 | Mammalia; Theria; Euth | GCA_020387435.1 | NCBI | ASM2038743v1 | Scaffold | 08.10.21 | The Ohio State University | 38579 | 2298463 |
| HLminAus1 | Miniopterus australis | little long-fingered bat | | 117605 | Mammalia; Theria; Euth | GCA_985616665.1 | Bat1K 21 Families project; Morales et al. Nature 2026 | | | 22.11.21 | | 44086281 | 84057630 |
| HLminFuli1 | Miniopterus fuliginosus | Japanese long-fingered bat | Miniopterus schreib | 187007 | Mammalia; Theria; Euth | GCA_051201465.1 | NCBI | ASM5120146v1 | Contig | 03.07.25 | Chinese Academy of Scienc | 52416241 | 52416241 |
| HLminNat1 | Miniopterus natalensis | Natal long-fingered bat | Miniopterus schreib | 291302 | Mammalia; Theria; Euth | GCA_001595765.1 | NCBI | Mnat.v1 | Scaffold | 22.03.16 | University of California, San | 29777 | 4315193 |
| HLminNat2A | Miniopterus natalensis | Natal long-fingered bat | Vespertilio natalens | 291302 | Mammalia; Theria; Euth | GCA_054644295.1 | Bat1K 21 Families project; Morales et al. Nature 2026 | | | 01.09.24 | | 27957764 | 87828664 |
| HLminNat2B | Miniopterus natalensis | Natal long-fingered bat | Vespertilio natalens | 291302 | Mammalia; Theria; Euth | GCA_054644305.1 | NCBI | | | 01.09.24 | | 27987485 | 85238108 |
| HLminSch1 | Miniopterus schreibersii | Schreibers long-fingered bat | Schreibers's long-fi | 9433 | Mammalia; Theria; Euth | GCA_004026525.1 | NCBI | MinSch_v1_BIUU | Scaffold | 16.01.19 | Broad Institute | 82539 | 108707 |
| HLminSch2A | Miniopterus schreibersii | Schreibers long-fingered bat | Schreibers's long-fi | 9433 | Mammalia; Theria; Euth | GCA_964146895.1 | NCBI | mMinSch1.hap1.1 | Chromosome | 06.06.24 | WELLCOME SANGER INST | 2292542 | 86279620 |
| HLminSch2B | Miniopterus schreibersii | Schreibers long-fingered bat | Schreibers's long-fi | 9433 | Mammalia; Theria; Euth | GCA_964145185.1 | NCBI | mMinSch1.hap2.1 | Scaffold | 04.06.24 | WELLCOME SANGER INST | 2346505 | 84995947 |
| HLminSchr3A | Miniopterus schreibersii | Schreibers long-fingered bat | Miniopterus schreib | 9433 | Mammalia; Theria; Euth | GCA_964146895.2 | NCBI | mMinSch1.hap1.2 | Chromosome | 05.04.25 | WELLCOME SANGER INST | 28014000 | 87795433 |
| HLminSchr3B | Miniopterus schreibersii | Schreibers long-fingered bat | Schreibers's long-fi | 9433 | Mammalia; Theria; Euth | GCA_964145185.2 | NCBI | mMinSch1.hap2.2 | Scaffold | 05.04.25 | WELLCOME SANGER INST | 31768015 | 87054363 |
| HLmioTal1 | Miopithecus talapoin | talapoin | Cercopithecus talap | 36231 | Mammalia; Theria; Euth | DNA Zoo Consortium | DNA Zoo Consortium | | | 14.07.22 | | 75535 | 99916881 |
| HLmirAng2 | Mirounga angustirostris | Northern elephant seal | | 9716 | Mammalia; Theria; Euth | DNA Zoo Consortium | DNA Zoo Consortium | | | 03.07.20 | | 75715 | 139676048 |
| HLmirLeo1 | Mirounga leonina | Southern elephant seal | | 9715 | Mammalia; Theria; Euth | GCA_011800145.1 | NCBI | KU_Mleo_1.0 | Scaffold | 31.03.20 | Earth Biogenome Project | 197908 | 54232831 |
| HLmirCoq1 | Mirza coquereli | Coquerels mouse lemur | Microcebus coquer | 47180 | Mammalia; Theria; Euth | GCA_004024645.1 | NCBI | MizCoq_v1_BIUU | Scaffold | 15.01.19 | Broad Institute | 60596 | 79947 |
| HLmirZaz1 | Mirza zaza | Northern giant mouse lemur | | 339999 | Mammalia; Theria; Euth | GCA_008750895.1 | NCBI | Mzaz_1.0 | Scaffold | 30.09.19 | Duke University | 73499 | 75843 |
| HLmogWogu2 | Mogera wogura | Japanese mole | Talpa wogura | 62295 | Mammalia; Theria; Euth | GCA_054767415.1 | NCBI | Mwogura_1.0 | Scaffold | 11.04.25 | Hokkaido University | 105512 | 40941171 |
| HLmolAlv1 | Molossus alvarezi | Alvarezs mastiff bat | | 1552295 | Mammalia; Theria; Euth | GCA_031001765.1 | NCBI | BBF_mMolAlv_v1 | Scaffold | 30.08.23 | Bat1K | 4060325 | 113916765 |
| HLmolAlv2A | Molossus alvarezi | Alvarezs mastiff bat | | 1552295 | Mammalia; Theria; Euth | GCA_037157525.1 | NCBI | mMolAlv2.hap1 | Chromosome | 15.03.24 | Bat1K Project | 63410948 | 112651663 |
| HLmolAlv2B | Molossus alvarezi | Alvarezs mastiff bat | | 1552295 | Mammalia; Theria; Euth | GCA_037176705.1 | NCBI | mMolAlv2.hap2 | Chromosome | 15.03.24 | Bat1K Project | 69284146 | 113334338 |
| HLmolMol2 | Molossus molossus | Pallass mastiff bat | | 27622 | Mammalia; Theria; Euth | GCA_014108415.1 | NCBI, Bat1K | | | 28.04.19 | | 21658165 | 110665204 |
| HLmolNig1 | Molossus nigricans | northern black mastiff bat | | 2997257 | Mammalia; Theria; Euth | GCA_026936385.1 | NCBI | BBF_mMolNig1_v1 | Scaffold | 16.12.22 | Bat1K | 21886250 | 81933988 |
| HLmolNig2A | Molossus nigricans | Northern black mastiff bat | | 2997257 | Mammalia; Theria; Euth | GCA_039880945.1 | NCBI | mMolNig1.hap1 | Chromosome | 29.05.24 | Bat1K Project | 74731956 | 114338547 |
| HLmolNig2B | Molossus nigricans | Northern black mastiff bat | | 2997257 | Mammalia; Theria; Euth | GCA_039880925.1 | NCBI | mMolNig1.hap2 | Chromosome | 29.05.24 | Bat1K Project | 73223485 | 112648841 |
| HLmonMona1 | Monachus monachus | Mediterranean monk seal | Phoca monachus | 248254 | Mammalia; Theria; Euth | GCA_976986665.1 | NCBI | mMonMoa1.1 | Chromosome | 08.11.25 | NBIS (National Bioinformatic | 90875510 | 157001452 |
| HLmonDom6 | Monodelphis domestica | gray short-tailed opossum | Didelphys domestic | 13616 | Mammalia; Theria; Meta | GCF_027887165.1 | NCBI | mMonDom1.pri | Chromosome | 18.01.23 | Vertebrate Genomes Project | 3910714 | 538302405 |
| HLmonMon1 | Monodon monoceros | narwhal | | 40151 | Mammalia; Theria; Euth | GCA_005190385.2 | NCBI | NGI_Narwhal_1 | Scaffold | 06.05.19 | The Narwhal Genome Initiat | 255327 | 107566389 |
| HLmonMon2 | Monodon monoceros | narwhal | | 40151 | Mammalia; Theria; Euth | GCA_005190385.3 | NCBI, JoanaDamas | | | 03.01.21 | | 22031227 | 108465051 |
| HLpraDel1 | Montemys delectorum | delectable soft-furred mouse | Praomys delectoru | 119565 | Mammalia; Theria; Euth | GCA_019843815.1 | NCBI | ASM1984381v1 | Scaffold | 01.09.21 | University of Pennsylvania | 13907 | 22327 |
| HLmopCon1 | Mops condylurus | Angolan free-tailed bat | | 258863 | Mammalia; Theria; Euth | GCA_043748645.1 | NCBI, Bat1K | | | 08.09.21 | | 56964224 | 105478936 |
| HLmopPli2 | Mops plicatus | wrinkle-lipped free-tailed bat | Vespertilio plicatus, | 3370289 | Mammalia; Theria; Euth | Sciencedb https://doi.org | Sciencedb https://doi.org/10.57760/sciencedb.11285 | | | 25.12.24 | | 76860 | 1134047 |

### Supplementary Table 7: Mammalian genomes aligned to the human, mouse, rat, naked mole rat, and Masai giraffe T2T assemblies.

Reference species are in bold.

| Assembly name | Species | Common name | Other species names | Species Taxonomy ID | Taxonomic Lineage | NCBI accession | Source of assembly | NCBI assembly name | NCBI assembly status | Submission date | Submitter organization | contig N50 (bp) | scaffold N50 (bp) |
|---|---|---|---|---|---|---|---|---|---|---|---|---|---|
| HLmorBla1 | Mormoops blainvillei | Antillean ghost-faced bat | Mormoops blainvilli | 118852 | Mammalia; Theria; Euth | GCA_004026545.1 | NCBI | MorMeg_v1_BIUU | Scaffold | 16.01.19 | Broad Institute | 142682 | 156292 |
| HLmorMeg1 | Mormoops megalophylla | ghost-faced bat | | 59460 | Mammalia; Theria; Euth | GCA_985614085.1 | Bat1K 21 Families project; Morales et al. Nature 2026 | | | 22.11.21 | | 45062019 | 133489214 |
| HLmosBer2 | Moschus berezovskii | Chinese forest musk deer | | 68408 | Mammalia; Theria; Euth | DNA Zoo Consortium | DNA Zoo Consortium | | | 10.11.21 | | 39448 | 102122392 |
| HLmosBer3 | Moschus berezovskii | Chinese forest musk deer | | 68408 | Mammalia; Theria; Euth | GCA_022376915.1 | NCBI | ASM2237691v1 | Scaffold | 23.02.22 | Northwestern Polytechnical | 15241556 | 102413370 |
| HLmosBere4 | Moschus berezovskii | Chinese forest musk deer | | 68408 | Mammalia; Theria; Euth | GCA_049115385.1 | NCBI | NW_MosBer_1.0 | Chromosome | 28.03.25 | Northwest A & F University | 91326797 | 111330059 |
| HLmosChr1 | Moschus chrysogaster | alpine musk deer | Moschus sifanicus | 68412 | Mammalia; Theria; Euth | GCA_006461725.1 | NCBI | NPU_MCHR_1.0 | Scaffold | 25.06.19 | Northwestern Polytechnical | 3769 | 100428 |
| HLmosMos1 | Moschus moschiferus | Siberian musk deer | | 68415 | Mammalia; Theria; Euth | GCA_004024705.2 | NCBI | MosMos_v2_BIUU_UCD | Scaffold | 15.07.19 | Broad Institute | 34785 | 11728851 |
| HLmunMug1 | Mungos mungo | banded mongoose | Viverra mungo | 210652 | Mammalia; Theria; Euth | GCA_004023785.1 | NCBI | MunMun_v1_BIUU | Scaffold | 15.01.19 | Broad Institute | 180702 | 236501 |
| HLmunCri2 | Muntiacus crinifrons | black muntjac | | 71854 | Mammalia; Theria; Euth | GCA_020276665.1 | NCBI | ASM2027666v1 | Chromosome | 05.10.21 | Northwestern Polytechnical | 25225000 | 646574120 |
| HLmunGon1 | Muntiacus gongshanensis | Gongshanensis muntjac | | 145526 | Mammalia; Theria; Euth | GCA_020226025.1 | NCBI | ASM2022602v1 | Scaffold | 04.10.21 | Northwestern Polytechnical | 24226309 | 24473636 |
| HLmunMun1 | Muntiacus muntjak | muntjak | Indian muntjac | 9888 | Mammalia; Theria; Euth | GCA_008782695.1 | NCBI | UCB_Mmun_1.0 | Chromosome | 07.10.19 | University of California, Berk | 215534 | 682452208 |
| HLmunRee1 | Muntiacus reevesi | Reeves muntjac | Chinese muntjac,R | 9886 | Mammalia; Theria; Euth | GCA_008787405.1 | NCBI | UCB_Mree_1.0 | Chromosome | 07.10.19 | University of California, Berk | 225142 | 94101870 |
| HLmunRee2 | Muntiacus reevesi | Reeves muntjac | Chinese muntjac,R | 9886 | Mammalia; Theria; Euth | GCA_020226045.1 | NCBI | ASM2022604v1 | Chromosome | 05.10.21 | Northwestern Polytechnical | 18600000 | 113316579 |
| HLmunRee3 | Muntiacus reevesi | Reeves muntjac | Reeves's muntjac,C | 9886 | Mammalia; Theria; Euth | GCF_963930625.1 | NCBI | mMunRee1.1 | Chromosome | 31.01.24 | WELLCOME SANGER INST | 5780196 | 114544513 |
| HLmunVag1 | Muntiacus vaginalis | Northern red muntjac | Muntiacus muntjac | 9887 | Mammalia; Theria; Euth | GCA_039877825.1 | NCBI | ASM3987782v1 | Chromosome | 29.05.24 | Hainan University | 29270234 | 700271098 |
| HLmurAurFea1 | Murina feae | Little tube-nosed bat | Murina aurata feae | 1453894 | Mammalia; Theria; Euth | GCA_004026665.1 | NCBI | MurFea_v1_BIUU | Scaffold | 16.01.19 | Broad Institute | 23400 | 26051 |
| HLmurHil1 | Murina hilgendorfi | Hilgendorfs tube-nosed bat | Harpiocephalus hilg | 685731 | Mammalia; Theria; Euth | Sciencedb https://doi.org | Sciencedb https://doi.org/10.57760/sciencedb.11285 | | | 25.12.24 | | 62308 | 100625229 |
| HLmusCar1 | Mus caroli | Ryukyu mouse | ricefield mouse,Mu | 10089 | Mammalia; Theria; Euth | GCA_900094665.2 | NCBI | CAROLI_EIJ_v1.1 | Chromosome | 28.04.17 | EBI | 30916 | 122627250 |
| HLmusMin1 | Mus minutoides | Southern African pygmy mouse | Nannomys minutoid | 10105 | Mammalia; Theria; Euth | GCA_902729475.2 | NCBI | Mus_minutoides_I6164_v1 | Scaffold | 25.09.20 | INSTITUT DES SCIENCES | 74168 | 6564238 |
| **HLmusMusc42** | **Mus musculus** | **House mouse** | **Mus sp. 129SV,Ba** | **10090** | **Mammalia; Theria; Eut** | **GCA_056825265.1** | **NCBI** | **T2T_mhaESC_v1.5** | **Complete genom** | **21.04.26** | **Westlake University** | **141298708** | **141298708** |
| HLmusMusc41 | Mus musculus | House mouse | Mus sp. 129SV,Bal | 10090 | Mammalia; Theria; Euth | GCA_949316315.1 | NCBI | mMusMuc1.1 | Chromosome | 08.04.23 | WELLCOME SANGER INST | 39533248 | 132150484 |
| mm10 | Mus musculus | house mouse | transgenic mice,LK | 10090 | Mammalia; Theria; Euth | GCF_000001635.20 | NCBI | GRCm38 | Chromosome | 09.01.12 | Genome Reference Consort | 32273079 | 52589046 |
| mm39 | Mus musculus | house mouse | mouse,LK3 transge | 10090 | Mammalia; Theria; Euth | GCF_000001635.27 | NCBI | GRCm39 | Chromosome | 24.06.20 | Genome Reference Consort | 59462871 | 106145001 |
| HLmusMusMol40 | Mus musculus molossinus | Japanese wild mouse | LK3 transgenic mic | 57486 | Mammalia; Theria; Euth | GCA_921999095.1 | NCBI | JF1_MsJ_v2 | Scaffold | 17.12.21 | EMBL-EBI, WELLCOME TR | 14436447 | 132291597 |
| HLmusPah1 | Mus pahari | shrew mouse | Gairdner's shrewmo | 10093 | Mammalia; Theria; Euth | GCA_900095145.2 | NCBI | PAHARI_EIJ_v1.1 | Chromosome | 28.04.17 | EBI | 29465 | 111406228 |
| HLmusSpi1 | Mus spicilegus | steppe mouse | mound-building mo | 10103 | Mammalia; Theria; Euth | GCA_003336285.1 | NCBI | MUSP714 | Scaffold | 23.07.18 | Oklahoma State Universtiy | 30918 | 2198966 |
| HLmusSpr2 | Mus spretus | Western wild mouse | Mus musculus spre | 10096 | Mammalia; Theria; Euth | GCA_921997135.2 | NCBI | SPRET_EiJ_v3 | Chromosome | 30.06.22 | EMBL-EBI, WELLCOME TR | 10023970 | 129120363 |
| HLmusAve1 | Muscardinus avellanarius | hazel dormouse | hazel mouse | 39082 | Mammalia; Theria; Euth | GCA_004027005.1 | NCBI | MusAve_v1_BIUU | Scaffold | 16.01.19 | Broad Institute | 44294 | 59013 |
| HLmusAvel2 | Muscardinus avellanarius | Hazel dormouse | Mus avellanarius,ha | 39082 | Mammalia; Theria; Euth | GCA_963383645.1 | NCBI | mMusAve1.1 | Chromosome | 26.08.23 | WELLCOME SANGER INST | 2432660 | 119481734 |
| HLmusErm1 | Mustela erminea | ermine | stoat,short-tailed w | 36723 | Mammalia; Theria; Euth | GCA_009829155.1 | NCBI | mMusErm1.Pri | Chromosome | 03.01.20 | Vertebrate Genomes Project | 36329944 | 130149454 |
| HLmusEve1 | Mustela eversmannii | Steppe polecat | Mustela eversmann | 77149 | Mammalia; Theria; Euth | GCA_963422785.1 | NCBI | Steppe Polecat genome ass | Scaffold | 13.09.23 | the earlham insitute | 247290 | 64250083 |
| HLmusLut1 | Mustela lutreola | European mink | mink | 9666 | Mammalia; Theria; Euth | GCF_030435805.1 | NCBI | mMusLut2.pri | Chromosome | 13.07.23 | Vertebrate Genomes Project | 83356672 | 154078643 |
| HLmusNig1 | Mustela nigripes | black-footed ferret | | 77151 | Mammalia; Theria; Euth | GCA_022355385.1 | NCBI | MUSNIG.SB6536 | Chromosome | 24.02.22 | Smithsonian Institution | 148763 | 145433501 |
| HLmusNiv1 | Mustela nivalis | least weasel | | 36239 | Mammalia; Theria; Euth | GCA_019141155.1 | NCBI | MusNiv_Pri1.0 | Scaffold | 06.07.21 | CIBIO-InBIO | 195927 | 24899452 |
| HLmusNiva2A | Mustela nivalis | Least weasel | | 36239 | Mammalia; Theria; Euth | GCA_964662115.1 | NCBI | mMusNiv2.hap1.1 | Chromosome | 03.01.25 | WELLCOME SANGER INST | 1161649 | 115392379 |
| HLmusNivaVul3A | Mustela nivalis vulgaris | Least weasel | | 3696914 | Mammalia; Theria; Euth | GCA_057128415.1 | NCBI | mMusNiv1.hap1 | Chromosome | 30.04.26 | Vertebrate Genomes Project | 18293025 | 116385262 |
| HLmusFur2 | Mustela putorius furo | domestic ferret | Putorius putorius,E | 9669 | Mammalia; Theria; Euth | GCA_011764305.1 | NCBI | ASM1176430v1 | Contig | 27.03.20 | JCVI | 23598655 | 23598655 |
| HLmusPutFur2 | Mustela putorius furo | domestic ferret | black ferret,Europe | 9669 | Mammalia; Theria; Euth | GCF_011764305.1 | NCBI | ASM1176430v1.1 | Contig | 27.03.20 | JCVI | 23598655 | 23598655 |
| HLmusSibi1 | Mustela sibirica | Siberian weasel | | 36240 | Mammalia; Theria; Euth | GCA_048197585.1 | NCBI | ASM4819758v1 | Scaffold | 28.02.25 | Institute of Molecular and Ce | 37900 | 48136 |
| HLmusStr1 | Mustela strigidorsa | Black-striped weasel | back-striped wease | 244218 | Mammalia; Theria; Euth | GCA_048197275.1 | NCBI | ASM4819727v1 | Chromosome | 27.02.25 | Institute of Molecular and Ce | 189835 | 113335649 |
| HLmyoCoy2 | Myocastor coypus | coypu | Mus coypus,coypu | 10157 | Mammalia; Theria; Euth | DNA Zoo Consortium | DNA Zoo Consortium | | | 07.10.24 | | 3975994 | 138704734 |
| HLmyoGla2 | Myodes glareolus | Bank vole | bank vole,Clethrion | 447135 | Mammalia; Theria; Euth | GCA_902806735.1 | NCBI | Bank_vole1_10x | Scaffold | 22.02.20 | LIV | 74950 | 20649317 |
| HLmyoGlar3 | Myodes glareolus | Bank vole | bank vole,Clethrion | 447135 | Mammalia; Theria; Euth | GCA_982192425.1 | NCBI | mMyoGla1.1 | Chromosome | 08.03.26 | WELLCOME SANGER INST | 14620921 | 90684812 |
| HLmyoAspa1 | Myospalax aspalax | False zokor | | 213498 | Mammalia; Theria; Euth | GCA_049190835.1 | NCBI | ASM4919083v1 | Chromosome | 31.03.25 | Lanzhou University | 37952886 | 89298488 |
| HLmyoPsil1 | Myospalax psilurus | Transbaikal zokor | | 146129 | Mammalia; Theria; Euth | GCA_049190895.1 | NCBI | ASM4919089v1 | Chromosome | 31.03.25 | Lanzhou University | 23106468 | 76917133 |
| HLmyoAui1 | Myotis auriculus | Southwestern myotis | Myotis evotis auricu | 321263 | Mammalia; Theria; Euth | GCA_056320785.1 | Bat1K 21 Families project, provided by Manny Vazquez, PMID 42 | | | 24.08.24 | | 80406180 | 99473469 |
| myoBra1 | Myotis brandtii | Brandts myotis bat | | 109478 | Mammalia; Theria; Euth | GCF_000412655.1 | NCBI | ASM41265v1 | Scaffold | 28.06.13 | BGI | 23289 | 3225832 |
| HLmyoCal2 | Myotis californicus | California Myotis | Vespertilio californic | 257882 | Mammalia; Theria; Euth | GCA_056320955.1 | Bat1K 21 Families project, provided by Manny Vazquez, PMID 42 | | | 21.08.24 | | 94581416 | 101286765 |
| HLmyoChi1 | Myotis chinensis | large myotis | Vespertilio chinens | 225399 | Mammalia; Theria; Euth | Sciencedb https://doi.org | Sciencedb https://doi.org/10.57760/sciencedb.11285 | | | 26.12.24 | | 31755 | 91380839 |
| HLmyoDau2 | Myotis daubentonii | Daubentons bat | Myotis daubentoni, | 98922 | Mammalia; Theria; Euth | GCF_963259705.1 | NCBI | mMyoDau2.1 | Chromosome | 20.08.23 | WELLCOME SANGER INST | 3062752 | 102234773 |
| HLmyoDaub3A | Myotis daubentonii | Daubentons bat | Wasserfledermaus, | 98922 | Mammalia; Theria; Euth | GCA_963259705.2 | NCBI | mMyoDau2.hap1.2 | Chromosome | 09.04.25 | WELLCOME SANGER INST | 28718153 | 101535203 |
| myoDav1 | Myotis davidii | Davids myotis bat | | 225400 | Mammalia; Theria; Euth | GCF_000327345.1 | NCBI | ASM32734v1 | Scaffold | 20.12.12 | BGI | 15182 | 3454484 |
| HLmyoEma1A | Myotis emarginatus | Geoffroys bat | Vespertilio emargin | 109480 | Mammalia; Theria; Euth | GCA_965115925.1 | NCBI | mMyoEma1.hap1.1 | Chromosome | 24.01.25 | WELLCOME SANGER INST | 2127843 | 96276321 |
| HLmyoEma1B | Myotis emarginatus | Geoffroys bat | Vespertilio emargin | 109480 | Mammalia; Theria; Euth | GCA_965115945.1 | NCBI | mMyoEma1.hap2.1 | Scaffold | 24.01.25 | WELLCOME SANGER INST | 2102766 | 96450164 |
| HLmyoEmar2A | Myotis emarginatus | Geoffroys bat | Vespertilio emargin | 109480 | Mammalia; Theria; Euth | GCA_965115925.2 | NCBI | mMyoEma1.hap1.2 | Chromosome | 14.04.25 | WELLCOME SANGER INST | 48680186 | 99609134 |
| HLmyoEvo1 | Myotis evotis | long-eared Myotis | Vespertilio evotis | 257883 | Mammalia; Theria; Euth | GCA_056320405.1 | Bat1K 21 Families project, provided by Manny Vazquez, PMID 42 | | | 10.09.24 | | 100887357 | 100887357 |
| HLmyoFin1 | Myotis findleyi | Findleys myotis | | 3085897 | Mammalia; Theria; Euth | GCA_038630795.1 | NCBI | ASM3863079v1 | Scaffold | 29.04.24 | INSTITUTO POLITECNICO | 60830 | 92497854 |
| HLmyoLuc1 | Myotis lucifugus | little brown bat | | 59463 | Mammalia; Theria; Euth | DNA Zoo Consortium | DNA Zoo Consortium | | | 12.07.20 | | 61531 | 95464383 |
| HLmyoLuc2 | Myotis lucifugus | little brown bat | Vespertilio lucifugus | 59463 | Mammalia; Theria; Euth | GCA_048340685.1 | Bat1K 21 Families project, provided by Manny Vazquez, PMID 42 | | | 26.08.24 | | 89327978 | 98951147 |

### Supplementary Table 7: Mammalian genomes aligned to the human, mouse, rat, naked mole rat, and Masai giraffe T2T assemblies.

Reference species are in bold.

| Assembly name | Species | Common name | Other species names | Species Taxonomy ID | Taxonomic Lineage | NCBI accession | Source of assembly | NCBI assembly name | NCBI assembly status | Submission date | Submitter organization | contig N50 (bp) | scaffold N50 (bp) |
|---|---|---|---|---|---|---|---|---|---|---|---|---|---|
| HLmyoMyo6 | Myotis myotis | greater mouse-eared bat | | 51298 | Mammalia; Theria; Euth | GCA_014108235.1 | NCBI, Bat1K | | | 16.04.19 | | 11795106 | 94448911 |
| HLmyoMys2A | Myotis mystacinus | Whiskered bat | Vespertilio mystacin | 109479 | Mammalia; Theria; Euth | GCA_964094495.2 | NCBI | mMyoMys1.hap1.1 | Chromosome | 12.06.24 | WELLCOME SANGER INST | 2201046 | 99827109 |
| HLmyoMys2B | Myotis mystacinus | Whiskered bat | Vespertilio mystacin | 109479 | Mammalia; Theria; Euth | GCA_964195625.1 | NCBI | mMyoMys1.hap2.1 | Chromosome | 30.06.24 | WELLCOME SANGER INST | 2254345 | 98765083 |
| HLmyoMyst3A | Myotis mystacinus | Whiskered bat | Vespertilio mystacin | 109479 | Mammalia; Theria; Euth | GCA_964094495.3 | NCBI | mMyoMys1.hap1.2 | Chromosome | 26.10.25 | WELLCOME SANGER INST | 28343623 | 100246715 |
| HLmyoNat1A | Myotis nattereri | Natterers bat | Myotis nattererii,Ve | 109481 | Mammalia; Theria; Euth | GCA_964212035.1 | NCBI | mMyoNat1.hap1.1 | Chromosome | 02.08.24 | WELLCOME SANGER INST | 2065327 | 101144875 |
| HLmyoNat1B | Myotis nattereri | Natterers bat | Vespertilio natterer | 109481 | Mammalia; Theria; Euth | GCA_964212025.1 | NCBI | mMyoNat1.hap2.1 | Scaffold | 02.08.24 | WELLCOME SANGER INST | 2100158 | 97795217 |
| HLmyoNatt2A | Myotis nattereri | Natterers bat | Myotis nattererii,My | 109481 | Mammalia; Theria; Euth | GCA_964212035.2 | NCBI | mMyoNat1.hap1.2 | Chromosome | 28.03.25 | WELLCOME SANGER INST | 44226636 | 99996439 |
| HLmyoNatt2B | Myotis nattereri | Natterers bat | Vespertilio natterer | 109481 | Mammalia; Theria; Euth | GCA_964212025.2 | NCBI | mMyoNat1.hap2.2 | Scaffold | 28.03.25 | WELLCOME SANGER INST | 47439000 | 99187516 |
| HLmyoNeso1A | Myotis nesopolus | Cucacao Myotis | | 1163727 | Mammalia; Theria; Euth | GCA_054855985.1 | NCBI | mMyoNes1.hap1 | Chromosome | 30.01.26 | Bat1K Project | 49124421 | 105520506 |
| HLmyoNig1 | Myotis nigricans | black myotis | | 153286 | Mammalia; Theria; Euth | Bat1K | Bat1K | | | 10.09.21 | | 59753591 | 109149422 |
| HLmyoOcc1 | Myotis occultus | Arizona Myotis | | 2497118 | Mammalia; Theria; Euth | GCA_056320795.1 | Bat1K 21 Families project, provided by Manny Vazquez, PMID 42 | | | 24.08.24 | | 88523079 | 98960009 |
| HLmyoPilo1A | Myotis pilosatibialis | Northern hairy-legged myotis | Myotis keaysi pilos | 2940081 | Mammalia; Theria; Euth | GCA_057888715.1 | NCBI | mMyoPil1.hap1 | Chromosome | 03.06.26 | Bat1K Project | 59709451 | 111979193 |
| HLmyoRic2 | Myotis pilosus | Ricketts big-footed Myotis | Myotis pilosus | 203696 | Mammalia; Theria; Euth | GCA_036010255.1 | NCBI | ASM3601025v1 | Contig | 23.01.24 | Chinese Academy of Scienc | 79957542 | 79957542 |
| HLmyoPil1 | Myotis pilosus | Ricketts big-footed Myotis | Myotis ricketti | 203696 | Mammalia; Theria; Euth | JBQVXG000000000 | provided by Huabin Zhao; https://sciety.org/articles/activity/10.212 | | | 15.04.24 | | 41290618 | 107200660 |
| HLmyoPla1 | Myotis planiceps | flat-headed Myotis | | 1209081 | Mammalia; Theria; Euth | GCA_036250175.1 | NCBI | ASM3625017v1 | Scaffold | 29.01.24 | INSTITUTO POLITECNICO | 13500 | 83203680 |
| HLmyoSep1 | Myotis septentrionalis | Northern long-eared myotis | | 258941 | Mammalia; Theria; Euth | DNA Zoo Consortium | DNA Zoo Consortium | | | 20.06.20 | | 205441 | 96689946 |
| HLmyoSoda1A | Myotis sodalis | Indiana bat | | 385036 | Mammalia; Theria; Euth | GCA_057945255.1 | NCBI | mMyoSod1.hap1 | Chromosome | 04.06.26 | Vertebrate Genomes Project | 55522871 | 101681551 |
| HLmyoThy2 | Myotis thysanodes | Fringed myotis | | 153287 | Mammalia; Theria; Euth | GCA_056320715.1 | Bat1K 21 Families project, provided by Manny Vazquez, PMID 42 | | | 24.08.24 | | 94109772 | 101229579 |
| HLmyoTric2A | Myotis tricolor | Cape hairy bat | Vespertilio tricolor | 233765 | Mammalia; Theria; Euth | GCA_054824995.1 | NCBI | mMyoTri1.hap1 | Chromosome | 29.01.26 | Bat1K Project | 59717690 | 101392957 |
| HLmyoVel1 | Myotis velifer | Cave myotis | cave myotis,Vespe | 9435 | Mammalia; Theria; Euth | GCA_056320415.1 | Bat1K 21 Families project, provided by Manny Vazquez, PMID 42 | | | 25.08.24 | | 92311868 | 98831194 |
| HLmyoViv1 | Myotis vivesi | fish-eating bat | | 233766 | Mammalia; Theria; Euth | GCA_035771395.1 | NCBI | ASM3577139v1 | Scaffold | 17.01.24 | INSTITUTO POLITECNICO | 68740 | 91830945 |
| HLmyoViv2 | Myotis vivesi | fish-eating bat | | 233766 | Mammalia; Theria; Euth | GCA_985617425.1 | Bat1K 21 Families project; Morales et al. Nature 2026 | | | 09.02.24 | | 11392062 | 99964322 |
| HLmyoVol2 | Myotis volans | Long-legged myotis | Vespertilio volans | 159335 | Mammalia; Theria; Euth | GCA_056320705.1 | Bat1K 21 Families project, provided by Manny Vazquez, PMID 42 | | | 20.08.24 | | 95393848 | 100618793 |
| HLmyoYum1A | Myotis yumanensis | Yuma myotis | Vespertilio yumane | 159337 | Mammalia; Theria; Euth | GCA_028536395.1 | NCBI | mMyoYum1.0.hap2 | Scaffold | 07.02.23 | UCLA | 26795370 | 94205551 |
| HLmyoYum1B | Myotis yumanensis | Yuma myotis | Vespertilio yumane | 159337 | Mammalia; Theria; Euth | GCA_028538775.1 | NCBI | mMyoYum1.0.hap1 | Scaffold | 10.02.23 | UCLA | 28025655 | 99144700 |
| HLmyrFas1 | Myrmecobius fasciatus | numbat | | 55782 | Mammalia; Theria; Meta | DNA Zoo Consortium | DNA Zoo Consortium | | | 23.05.22 | | 18380 | 321462950 |
| HLmyrTri2 | Myrmecophaga tridactyla | giant anteater | | 71006 | Mammalia; Theria; Euth | DNA Zoo Consortium | DNA Zoo Consortium | | | 13.07.22 | | 1101534 | 111305850 |
| HLmysTub2 | Mystacina tuberculata | New Zealand lesser short-tailed bat | | 94961 | Mammalia; Theria; Euth | GCA_985612315.1 | Bat1K 21 Families project; Morales et al. Nature 2026 | | | 13.06.24 | | 12452606 | 166916748 |
| HLmyzAur1 | Myzopoda aurita | Madagascar sucker-footed bat | | 155038 | Mammalia; Theria; Euth | GCA_985615965.1 | Bat1K 21 Families project; Morales et al. Nature 2026 | | | 22.11.21 | | 59862867 | 203441127 |
| HLnanDam2 | Nanger dama | Dama gazelle | Gazella dama | 67940 | Mammalia; Theria; Euth | GCA_917880005.1 | NCBI | ORGONE_02 | Scaffold | 18.11.21 | IBE (Institut de Biologia Evo | 37125998 | 37125998 |
| HLnanDamRuf3 | Nanger dama ruficollis | Dama gazelle | Gazella dama,Gaze | 67941 | Mammalia; Theria; Euth | DNA Zoo Consortium | DNA Zoo Consortium | | | 30.05.22 | | 549883 | 156272796 |
| HLnanGra1 | Nanger granti | Grants gazelle | Gazella granti | 27591 | Mammalia; Theria; Euth | GCA_006408635.1 | NCBI | GTG | Scaffold | 24.06.19 | Northwestern Polytechnical | 7454 | 528456 |
| nanGal1 | Nannospalax galili | Upper Galilee mountains blind mo | Spalax galili,Nanno | 1026970 | Mammalia; Theria; Euth | GCF_000622305.1 | NCBI | S.galili_v1.0 | Scaffold | 05.06.14 | BGI | 30353 | 3618479 |
| HLnasLarv2 | Nasalis larvatus | Proboscis monkey | Cercopithecus larva | 43780 | Mammalia; Theria; Euth | GCA_047834645.1 | NCBI | ASM4783464v1 | Chromosome | 18.02.25 | Northwest University | 4333480 | 135457967 |
| nasLar1 | Nasalis larvatus | proboscis monkey | | 43780 | Mammalia; Theria; Euth | GCA_000772465.1 | NCBI | Charlie1.0 | Chromosome | 10.11.14 | Proboscis Monkey Functiona | 13295 | 137426304 |
| HLnasNar1 | Nasua narica | White-nosed coati | | 352831 | Mammalia; Theria; Euth | DNA Zoo Consortium | DNA Zoo Consortium | | | 02.08.20 | | 64078 | 119764535 |
| HLnatTum1 | Natalus tumidirostris | Trinidadian funnel-eared bat | | 59487 | Mammalia; Theria; Euth | GCA_985614685.1 | Bat1K 21 Families project; Morales et al. Nature 2026 | | | 04.11.20 | | 49876460 | 189753954 |
| HLneoFus1 | Neodon fuscus | Smokey vole | Lasiopodomys fusc | 771787 | Mammalia; Theria; Euth | GCA_047571435.1 | NCBI | SNNU_Nfu_v1 | Chromosome | 10.02.25 | Shaanxi Normal University | 25369699 | 83801500 |
| HLneoShe1 | Neodon shergylaensis | Shergyla mountain vole | | 2613871 | Mammalia; Theria; Euth | GCA_025134845.1 | NCBI | SAF_Nshe_1.1 | Scaffold | 02.09.22 | BGI | 52341 | 10847872 |
| HLneoChir1A | Neoeptesicus chiriquinus | Chiriquinan serotine | Eptesicus chiriquinu | 3371121 | Mammalia; Theria; Euth | GCA_054100705.1 | NCBI | mEptChi1.hap1 | Chromosome | 18.12.25 | Bat1K Project | 43086391 | 104867932 |
| HLneoChir1B | Neoeptesicus chiriquinus | Chiriquinan serotine | Eptesicus chiriquinu | 3371121 | Mammalia; Theria; Euth | GCA_054099605.1 | NCBI | mEptChi1.hap2 | Chromosome | 18.12.25 | Bat1K Project | 51935836 | 102867081 |
| HLneoFuri1A | Neoeptesicus furinalis | Argentine brown bat | Vespertilio furinalis | 3371123 | Mammalia; Theria; Euth | GCA_054644455.1 | NCBI | mEptFur1.hap1 | Chromosome | 22.01.26 | Bat1K Project | 55411905 | 103997655 |
| HLneoDia1 | Neofelis diardi | Sunda clouded leopard | Felis diardi,Neofelis | 427616 | Mammalia; Theria; Euth | GCA_027422475.1 | NCBI | ASM2742247v1 | Scaffold | 27.12.22 | Smithsonian Institution | 49020 | 1386763 |
| HLneoNeb2 | Neofelis nebulosa | Clouded leopard | Felis nebulosa | 61452 | Mammalia; Theria; Euth | GCF_028018385.1 | NCBI | mNeoNeb1.pri | Chromosome | 31.01.23 | Vertebrate Genomes Project | 51579577 | 150204169 |
| HLneoFeli1 | Neogale felipei | Colombian weasel | Mustela felipei | 3350059 | Mammalia; Theria; Euth | GCA_058939665.1 | NCBI | ASM5893966v1 | Scaffold | 05.07.26 | Iridian Genomes | 4327 | 196022016 |
| HLneoFren1 | Neogale frenata | Long-tailed weasel | Mustela frenata | 3370370 | Mammalia; Theria; Euth | GCA_058940655.1 | NCBI | ASM5894065v1 | Scaffold | 05.07.26 | Iridian Genomes | 3070 | 196213696 |
| HLneoVis2 | Neogale vison | American mink | Neovison vison,min | 452646 | Mammalia; Theria; Euth | GCF_020171115.1 | NCBI | ASM_NN_V1 | Chromosome | 29.09.21 | Dalhousie University | 220349319 | 220349319 |
| HLneoViso3A | Neogale vison | American mink | mink,Neovison viso | 452646 | Mammalia; Theria; Euth | GCA_964106545.1 | NCBI | mNeoVis2.hap1.1 | Chromosome | 06.06.24 | WELLCOME SANGER INST | 1439238 | 221119109 |
| HLneoSch2 | Neomonachus schauinslandi | Hawaiian monk seal | Monachus schauins | 29088 | Mammalia; Theria; Euth | DNA Zoo Consortium | DNA Zoo Consortium | | | 01.11.21 | | 455907 | 149571140 |
| neoSch1 | Neomonachus schauinslandi | Hawaiian monk seal | Monachus schauins | 29088 | Mammalia; Theria; Euth | GCF_002201575.1 | NCBI | ASM220157v1 | Scaffold | 20.06.17 | Johns Hopkins University | 112698 | 29518589 |
| HLneoAsiSun2 | Neophocaena sunameri | East Asian finless porpoise | Neophocaena asiae | 861190 | Mammalia; Theria; Euth | GCA_026225855.1 | NCBI | ASM2622585v1 | Chromosome | 18.11.22 | Freshwater Fisheries Resea | 84691504 | 122398165 |
| HLneoFlor1A | Neotoma floridana | Eastern woodrat | | 42409 | Mammalia; Theria; Euth | GCA_050000055.1 | NCBI | mNeoFlo1.hap1 | Chromosome | 29.04.25 | Vertebrate Genomes Project | 28556977 | 95007747 |
| HLneoLep1 | Neotoma lepida | desert woodrat | | 56216 | Mammalia; Theria; Euth | GCA_001675575.1 | NCBI | ASM167557v1 | Scaffold | 23.06.16 | University of Utah | 9584 | 151693 |
| HLneoAls1 | Neotomodon alstoni | Mexican volcano mouse | | 230081 | Mammalia; Theria; Euth | DNA Zoo Consortium | DNA Zoo Consortium | | | 12.07.22 | | 51626 | 91625725 |
| HLneoMos1 | Neotragus moschatus | suni | | 66442 | Mammalia; Theria; Euth | GCA_006410615.1 | NCBI | SUN | Scaffold | 24.06.19 | Northwestern Polytechnical | 59277 | 952090 |
| HLneoPyg1 | Neotragus pygmaeus | royal antelope | | 1027985 | Mammalia; Theria; Euth | GCA_006410875.1 | NCBI | RAL | Scaffold | 24.06.19 | Northwestern Polytechnical | 30751 | 363895 |
| HLmicTal1 | Nesogale talazaci | Talazacs shrew tenrec | Microgale talazaci | 176115 | Mammalia; Theria; Euth | GCA_004026705.1 | NCBI | MicTal_v1_BIUU | Scaffold | 16.01.19 | Broad Institute | 56946 | 65143 |
| HLhemHyl1 | Nilgiritragus hylocrius | Nilgiri tahr | Hemitragus hylocriu | 330464 | Mammalia; Theria; Euth | GCA_004026825.1 | NCBI | HemHyl_v1_BIUU | Scaffold | 16.01.19 | Broad Institute | 66552 | 85340 |
| HLnocLep1 | Noctilio leporinus | greater bulldog bat | | 94963 | Mammalia; Theria; Euth | GCA_004026585.1 | NCBI | NocLep_v1_BIUU | Scaffold | 16.01.19 | Broad Institute | 135651 | 191494 |

### Supplementary Table 7: Mammalian genomes aligned to the human, mouse, rat, naked mole rat, and Masai giraffe T2T assemblies.

Reference species are in bold.

| Assembly name | Species | Common name | Other species names | Species Taxonomy ID | Taxonomic Lineage | NCBI accession | Source of assembly | NCBI assembly name | NCBI assembly status | Submission date | Submitter organization | contig N50 (bp) | scaffold N50 (bp) |
|---|---|---|---|---|---|---|---|---|---|---|---|---|---|
| HLnocLep2 | Noctilio leporinus | greater bulldog bat | | 94963 | Mammalia; Theria; Euth | GCA_985617315.1 | Bat1K 21 Families project; Morales et al. Nature 2026 | | | 16.11.20 | | 29813288 | 179444044 |
| HLnomLeu4 | Nomascus leucogenys | northern white-cheeked gibbon | Nomascus leucoge | 61853 | Mammalia; Theria; Euth | GCA_006542625.1 | NCBI | Asia_NLE_v1 | Chromosome | 02.07.19 | University of Washington | 12782853 | 35886894 |
| HLnomLeuc5 | Nomascus leucogenys | Northern white-cheeked gibbon | Hylobates concolor | 61853 | Mammalia; Theria; Euth | GCA_040113115.1 | NCBI | ASM4011311v1 | Chromosome | 12.06.24 | Shandong University of Tech | 102188915 | 124246014 |
| HLnomSik1 | Nomascus siki | southern white-cheeked gibbon | Hylobates concolor | 9586 | Mammalia; Theria; Euth | GCA_023783065.1 | NCBI | ASM2378306v1 | Scaffold | 17.06.22 | BGI-Shenzhen | 8523852 | 19995890 |
| HLnotEuge4 | Notamacropus eugenii | Tammar wallaby | Macropus eugenii,K | 9315 | Mammalia; Theria; Meta | GCF_028372415.1 | NCBI | mMacEug1.pri_v2 | Chromosome | 06.02.23 | Vertebrate Genomes Project | 15255043 | 489668034 |
| HLnotTyph2 | Notoryctes typhlops | Marsupial mole | Psammoryctes typh | 37699 | Mammalia; Theria; Meta | GCA_048126345.2 | NCBI | mNotTyp1.pri | Chromosome | 23.01.26 | Oz Mammals Genomics | 84282059 | 357300764 |
| HLnycAvi1 | Nyctalus aviator | birdlike noctule | | 187010 | Mammalia; Theria; Euth | GCA_036971965.1 | NCBI | NENU_Navi_1.0 | Chromosome | 06.03.24 | Northeast Normal University | 61249120 | 101856247 |
| HLnycLei1A | Nyctalus leisleri | Lesser noctule | Vespertilio Leisleri | 59465 | Mammalia; Theria; Euth | GCA_964264875.1 | NCBI | mNycLei1.hap1.1 | Chromosome | 21.09.24 | WELLCOME SANGER INST | 1871731 | 90881000 |
| HLnycLei1B | Nyctalus leisleri | Lesser noctule | Vespertilio Leisleri | 59465 | Mammalia; Theria; Euth | GCA_964264895.1 | NCBI | mNycLei1.hap2.1 | Scaffold | 21.09.24 | WELLCOME SANGER INST | 1846178 | 87604689 |
| HLnycLeis2A | Nyctalus leisleri | Lesser noctule | Vespertilio leisleri | 59465 | Mammalia; Theria; Euth | GCA_964264875.2 | NCBI | mNycLei1.hap1.2 | Chromosome | 03.04.25 | WELLCOME SANGER INST | 26125689 | 95320580 |
| HLnycLeis2B | Nyctalus leisleri | Lesser noctule | Vespertilio leisleri | 59465 | Mammalia; Theria; Euth | GCA_964264895.2 | NCBI | mNycLei1.hap2.2 | Scaffold | 02.04.25 | WELLCOME SANGER INST | 28373864 | 91354900 |
| HLnycPro4 | Nyctereutes procyonoides | raccoon dog | Canis procyonoides | 34880 | Mammalia; Theria; Euth | GCA_905146905.1 | NCBI | NYPRO_anot_genome | Scaffold | 14.02.21 | Senckenber Biodiversity and | 35077230 | 53959811 |
| HLnycVive1 | Nyctereutes viverrinus | Japanese raccoon dog | Nyctereutes procyo | 3370412 | Mammalia; Theria; Euth | GCA_059697925.1 | NCBI | Nyctereutes_viverrinus_asse | Scaffold | 13.06.26 | National Institute for Environ | 6148674 | 52355617 |
| HLnycThe1A | Nycteris thebaica | Egyptian slit-faced bat | | 59467 | Mammalia; Theria; Euth | GCA_985607365.1 | Bat1K 21 Families project; Morales et al. Nature 2026 | | | 15.11.22 | | 12637397 | 115797458 |
| HLnycBen1 | Nycticebus bengalensis | Bengal slow loris | | 261741 | Mammalia; Theria; Euth | GCA_023898255.1 | NCBI | ASM2389825v1 | Chromosome | 27.06.22 | BGI-Shenzhen | 19794679 | 128767214 |
| HLnycCou2 | Nycticebus coucang | slow loris | Tardigradus coucan | 9470 | Mammalia; Theria; Euth | GCF_027406575.1 | NCBI | mNycCou1.pri | Chromosome | 28.12.22 | Vertebrate Genomes Project | 41197715 | 135917784 |
| HLnycHum2 | Nycticeius humeralis | evening bat | | 27670 | Mammalia; Theria; Euth | GCA_007922795.1 | NCBI | NycHum_v1_BIUU | Scaffold | 08.08.19 | Broad Institute | 14267 | 15095 |
| HLochArge1 | Ochotona argentata | Helan Shan pika | Ochotona alpina ar | 1881634 | Mammalia; Theria; Euth | GCA_051943095.1 | NCBI | ASM5194309v1 | Scaffold | 12.08.25 | Inner Mongolia University | 33442122 | 33442122 |
| HLochCur1 | Ochotona curzoniae | black-lipped pika | Ochotona curzonae | 130825 | Mammalia; Theria; Euth | GCF_017591425.1 | NCBI | NIBS_Ocur_1.0 | Scaffold | 26.03.21 | National Institute of Biologica | 29562832 | 33876933 |
| HLochPri4 | Ochotona princeps | American pika | Arvicola princeps,s | 9978 | Mammalia; Theria; Euth | GCF_030435755.1 | NCBI | mOchPri1.hap1 | Chromosome | 13.07.23 | Vertebrate Genomes Project | 12191025 | 73962893 |
| octDeg1 | Octodon degus | degu | | 10160 | Mammalia; Theria; Euth | GCF_000260255.1 | NCBI | OctDeg1.0 | Scaffold | 01.05.12 | Broad Institute | 19847 | 12091372 |
| HLodoRos1 | Odobenus rosmarus | walrus | | 9707 | Mammalia; Theria; Euth | DNA Zoo Consortium | DNA Zoo Consortium | | | 05.07.20 | | 85053 | 154349455 |
| odoRosDiv1 | Odobenus rosmarus divergens | Pacific walrus | walrus | 9708 | Mammalia; Theria; Euth | GCF_000321225.1 | NCBI | Oros_1.0 | Scaffold | 16.01.13 | Marine mammals | 89951 | 2616778 |
| HLodoHem2 | Odocoileus hemionus | mule deer | | 9872 | Mammalia; Theria; Euth | DNA Zoo Consortium | DNA Zoo Consortium | | | 08.09.21 | | 28571243 | 72141738 |
| HLodoHem1 | Odocoileus hemionus hemionu | mule deer | | 9877 | Mammalia; Theria; Euth | GCA_004115125.1 | NCBI | UofA_Ohem_1.0 | Scaffold | 30.01.19 | University of Alberta | 113295 | 838758 |
| HLodoVir2 | Odocoileus virginianus | white-tailed deer | | 9874 | Mammalia; Theria; Euth | DNA Zoo Consortium | DNA Zoo Consortium | | | 11.09.20 | | 114510 | 69881861 |
| HLodoVir3 | Odocoileus virginianus | white-tailed deer | | 9874 | Mammalia; Theria; Euth | GCA_014726795.1 | NCBI | Odo_v1 | Scaffold | 24.09.20 | New England Biolabs | 5999512 | 17102683 |
| HLodoVirg4 | Odocoileus virginianus | White-tailed deer | | 9874 | Mammalia; Theria; Euth | GCF_023699985.2 | NCBI | Ovbor_1.2 | Chromosome | 17.10.24 | University of Illinois | 21769372 | 66396233 |
| HLokaJoh2 | Okapia johnstoni | okapi | | 86973 | Mammalia; Theria; Euth | DNA Zoo Consortium | DNA Zoo Consortium | | | 27.07.20 | | 36462 | 97427823 |
| HLokaJoh3 | Okapia johnstoni | okapi | | 86973 | Mammalia; Theria; Euth | GCA_024291935.1 | NCBI | TBG_Okapi_asm_v1 | Chromosome | 16.07.22 | Senckenberg Nature Resear | 61700678 | 102048473 |
| HLoliNigr1A | Oligoryzomys nigripes | Black-footed pygmy rice rat | Oryzomys delticola | 37017 | Mammalia; Theria; Euth | GCA_057876635.1 | NCBI | mOliNig2.hap1 | Chromosome | 03.06.26 | Vertebrate Genomes Project | 25325819 | 90490158 |
| HLondZib1 | Ondatra zibethicus | muskrat | Castor zibethicus | 10060 | Mammalia; Theria; Euth | GCA_004026605.1 | NCBI | OndZib_v1_BIUU | Scaffold | 16.01.19 | Broad Institute | 73746 | 89093 |
| HLonyAre1A | Onychomys arenicola | Chihuahuan grasshopper mouse | Onychomys torridu | 38679 | Mammalia; Theria; Euth | GCA_949786405.1 | NCBI | OncAre_H1_v1 | Chromosome | 08.04.23 | EMBL-EBI, WELLCOME TR | 26219289 | 108432058 |
| HLonyAre1B | Onychomys arenicola | Chihuahuan grasshopper mouse | Onychomys torridu | 38679 | Mammalia; Theria; Euth | GCA_949786425.1 | NCBI | OncAre_H2_v1 | Chromosome | 08.04.23 | EMBL-EBI, WELLCOME TR | 29018958 | 102486503 |
| HLonyLeu1 | Onychomys leucogaster | Northern grasshopper mouse | | 38668 | Mammalia; Theria; Euth | GCA_949786385.1 | NCBI | OncLeu_H2_v1 | Chromosome | 08.04.23 | EMBL-EBI, WELLCOME TR | 19200283 | 94124810 |
| HLonyTor1 | Onychomys torridus | southern grasshopper mouse | | 38674 | Mammalia; Theria; Euth | GCA_903995425.1 | NCBI | mOncTor1.1 | Chromosome | 21.08.20 | SC | 2276141 | 112723509 |
| HLorcOrc3 | Orcinus orca | killer whale | Orca | 9733 | Mammalia; Theria; Euth | GCA_937001465.1 | NCBI | mOrcOrc1.1 | Chromosome | 03.05.22 | WELLCOME SANGER INST | 45583382 | 114219206 |
| HLoreAme1 | Oreamnos americanus | mountain goat | Rocky Mountain go | 34873 | Mammalia; Theria; Euth | GCA_009758055.1 | NCBI | ASM975805v1 | Scaffold | 16.12.19 | Trent University | 24510 | 66616962 |
| HLoreOre1 | Oreotragus oreotragus | klipspringer | | 66444 | Mammalia; Theria; Euth | GCA_006410675.1 | NCBI | KSP | Scaffold | 24.06.19 | Northwestern Polytechnical | 42127 | 339390 |
| HLallBul1 | Orientallactaga bullata | Gobi jerboa | Allactaga bullata | 1041416 | Mammalia; Theria; Euth | GCA_004027895.1 | NCBI | AllBul_v1_BIUU | Scaffold | 16.01.19 | Broad Institute | 30651 | 36308 |
| HLoriSib2 | Orientallactaga sibirica | Mongolian five-toed jerboa | Allactaga sibirica | 234626 | Mammalia; Theria; Euth | GCA_041429955.1 | NCBI | ASM4142995v1 | Contig | 22.08.24 | Southern Marine Science an | 50637186 | 50637186 |
| HLornAna4 | Ornithorhynchus anatinus | platypus | duck-billed platypus | 9258 | Mammalia; Prototheria; | GCF_004115215.2 | NCBI | mOrnAna1.pri.v4 | Chromosome | 06.11.20 | Vertebrate Genomes Project | 15146802 | 83338043 |
| HLoryAfer3A | Orycteropus afer | Aardvark | Manis afer | 9818 | Mammalia; Theria; Euth | GCA_054668785.1 | NCBI | mOryAfe1.hap1 | Chromosome | 23.01.26 | Vertebrate Genomes Project | 166734673 | 655437740 |
| HLoryAfeAfe2 | Orycteropus afer afer | aardvark | | 1230840 | Mammalia; Theria; Euth | DNA Zoo Consortium | DNA Zoo Consortium | | | 02.02.21 | | 11933 | 644001617 |
| HLoryCuni5 | Oryctolagus cuniculus | Rabbit | domestic rabbit,Lep | 9986 | Mammalia; Theria; Euth | GCF_964237555.1 | NCBI | mOryCun1.1 | Chromosome | 31.08.24 | WELLCOME SANGER INST | 2030165 | 144279705 |
| HLoryCuni6 | Oryctolagus cuniculus | Rabbit | domestic rabbit,New | 9986 | Mammalia; Theria; Euth | GCA_051225735.1 | NCBI | ASM5122573v1 | Chromosome | 07.07.25 | Fujian University of Tradition | 138122305 | 148896876 |
| HLoryCunCun4 | Oryctolagus cuniculus cuniculu | rabbit | European rabbit,rab | 568996 | Mammalia; Theria; Euth | GCA_013371645.1 | NCBI | OryCun3.0 | Chromosome | 22.06.20 | Uppsala University | 1879078 | 140390130 |
| HLoryDam1 | Oryx dammah | scimitar-horned oryx | | 59534 | Mammalia; Theria; Euth | DNA Zoo Consortium | DNA Zoo Consortium | | | 13.07.20 | | 369170 | 100398400 |
| HLoryGaz1 | Oryx gazella | gemsbok | | 9958 | Mammalia; Theria; Euth | GCA_003945745.1 | NCBI | UCDavis_Ogaz_1 | Scaffold | 14.12.18 | University of California Davis | 19498 | 1579191 |
| HLotaByr1 | Otaria byronia | South American sea lion | Otaria flavescens | 161932 | Mammalia; Theria; Euth | CNGB Sequence Archiv | CNGB Sequence Archive | | | 16.10.21 | | 182371 | 144693955 |
| HLotoMan1 | Otocolobus manul | Pallas cat | Felis manul | 61408 | Mammalia; Theria; Euth | DNA Zoo Consortium | DNA Zoo Consortium | | | 08.10.24 | | 28432 | 130296758 |
| HLotoManu2 | Otocolobus manul | Pallas cat | Felis manul | 61408 | Mammalia; Theria; Euth | GCA_028564725.2 | NCBI | OtoMan_p1.0 | Chromosome | 27.11.23 | University of Minnnesota | 118180270 | 151944179 |
| HLotoMeg2 | Otocyon megalotis | bat-eared fox | | 9624 | Mammalia; Theria; Euth | DNA Zoo Consortium | DNA Zoo Consortium | | | 01.11.21 | | 616011 | 68620662 |
| HLotoCra1 | Otolemur crassicaudatus | thick-tailed bush baby | thick-tailed galago, | 9463 | Mammalia; Theria; Euth | DNA Zoo Consortium | DNA Zoo Consortium | | | 23.05.22 | | 73053 | 91872397 |
| otoGar3 | Otolemur garnettii | small-eared galago | Galago garnetti,Ga | 30611 | Mammalia; Theria; Euth | GCF_000181295.1 | NCBI | OtoGar3 | Scaffold | 16.03.11 | Broad Institute of MIT and H | 27100 | 13852661 |
| HLotoBeec1 | Otospermophilus beecheyi | California ground squirrel | Sciurus beecheyi,S | 34862 | Mammalia; Theria; Euth | GCA_051821045.1 | NCBI | Obeecheyi_v1 | Chromosome | 05.08.25 | University of Michigan | 418950 | 124984502 |
| HLoviMos1 | Ovibos moschatus | muskox | musk-ox,musk ox | 37176 | Mammalia; Theria; Euth | GCA_022533635.2 | NCBI | ASM2253363v2 | Scaffold | 16.05.22 | Trent University | 38369 | 13200690 |
| HLoviAmm1 | Ovis ammon | argali | | 30527 | Mammalia; Theria; Euth | GCA_003121645.1 | NCBI | O_ammon_KGZ_v1.0 | Scaffold | 11.05.18 | Northwest A&F University | 151569 | 72289505 |
| HLoviAmmoPol2 | Ovis ammon polii | Argali | Capra ammon | 230172 | Mammalia; Theria; Euth | GCA_028583565.1 | NCBI | CAU_O.ammon polii_1.0 | Chromosome | 10.02.23 | China Agricultural University | 74870268 | 102356453 |

### Supplementary Table 7: Mammalian genomes aligned to the human, mouse, rat, naked mole rat, and Masai giraffe T2T assemblies.

Reference species are in bold.

| Assembly name | Species | Common name | Other species names | Species Taxonomy ID | Taxonomic Lineage | NCBI accession | Source of assembly | NCBI assembly name | NCBI assembly status | Submission date | Submitter organization | contig N50 (bp) | scaffold N50 (bp) |
| --- | --- | --- | --- | --- | --- | --- | --- | --- | --- | --- | --- | --- | --- |
| HLoviAri6 | Ovis aries | sheep | Ovis ovis,Ovis orien | 9940 | Mammalia; Theria; Euth | GCF_016772045.2 | NCBI | ARS-UI_Ramb_v3.0 | Chromosome | 20.07.23 | University of Idaho | 43178051 | 101274418 |
| HLoviArie7 | Ovis aries | Sheep | lambs,domestic she | 9940 | Mammalia; Theria; Euth | GCA_040805955.1 | NCBI | T2T-sheep1.0 | Complete Genome | 22.07.24 | China Agricultural University | 103395564 | 103395564 |
| HLoviCan2 | Ovis canadensis | bighorn sheep | | 37174 | Mammalia; Theria; Euth | GCA_004026945.1 | NCBI | OviCan_v1_BIUU | Scaffold | 16.01.19 | Broad Institute | 55973 | 69397 |
| HLoviCana3 | Ovis canadensis | Bighorn sheep | | 37174 | Mammalia; Theria; Euth | GCF_042477335.2 | NCBI | ARS-UI_OviCan_v2 | Chromosome | 18.10.24 | Sheep Pangenome | 105224494 | 105224494 |
| HLoviNivLyd1 | Ovis nivicola lydekkeri | snow sheep | Ovis canadensis ni | 1867112 | Mammalia; Theria; Euth | GCA_903231385.1 | NCBI | OvNiv1.0 | Scaffold | 16.06.20 | LMU Munich | 1765443 | 2011554 |
| HLoviOri1 | Ovis orientalis | Asiatic mouflon | Ovis aries orientalis | 469796 | Mammalia; Theria; Euth | GCA_014523465.1 | NCBI | CAU_Oori_1.0 | Chromosome | 10.09.20 | INSTITUTE OF ZOOLOGY, | 42163491 | 103690580 |
| HLoviVign1 | Ovis vignei | Urial | Ovis aries vignei,O | 59896 | Mammalia; Theria; Euth | GCA_053525375.1 | NCBI | ASM5352537v1 | Contig | 18.11.25 | Yunnan agricultural universit | 28881536 | 28881536 |
| HLpacDup1 | Pachyuromys duprasi | fat-tailed gerbil | | 298894 | Mammalia; Theria; Euth | DNA Zoo Consortium | DNA Zoo Consortium | | | 11.04.21 | | 47150 | 70283636 |
| HLpagLar1 | Paguma larvata | Masked palm civet | Gulo larvatus | 9675 | Mammalia; Theria; Euth | GCA_030068075.1 | NCBI | ASM3006807v1 | Chromosome | 05.06.23 | Institute of Zoology, Guangd | 12856992 | 111806299 |
| HLpanPan4 | Pan paniscus | pygmy chimpanzee | bonobo | 9597 | Mammalia; Theria; Euth | GCA_029289425.3 | NCBI | | | 09.12.23 | | 147028407 | 147028407 |
| HLpanTro7 | Pan troglodytes | chimpanzee | Simia troglodytes | 9598 | Mammalia; Theria; Euth | GCA_028858775.2 | NCBI | | | 09.12.23 | | 146288486 | 146288486 |
| panTro6 | Pan troglodytes | chimpanzee | | 9598 | Mammalia; Theria; Euth | GCF_002880755.1 | NCBI | Clint_PTRv2 | Chromosome | 19.01.18 | University of Washington | 12268567 | 53103722 |
| HLpanLeo2 | Panthera leo | lion | Leo leo | 9689 | Mammalia; Theria; Euth | GCF_018350215.1 | NCBI | P.leo_Ple1_pat1.1 | Chromosome | 13.05.21 | Texas A&M University | 77781637 | 147402474 |
| HLpanLeo3A | Panthera leo | Lion | Felis leo,Leo leo | 9689 | Mammalia; Theria; Euth | GCA_046255005.1 | NCBI | Pleo_Luke_hap2X | Chromosome | 23.12.24 | Smithsonian Institution | 28885624 | 149413159 |
| HLpanLeo3B | Panthera leo | Lion | Leo leo,Felis leo | 9689 | Mammalia; Theria; Euth | GCA_046254995.1 | NCBI | Pleo_Luke_hap1Y | Chromosome | 23.12.24 | Smithsonian Institution | 36060956 | 148784156 |
| HLpanOnc1 | Panthera onca | jaguar | | 9690 | Mammalia; Theria; Euth | GCA_004023805.1 | NCBI | PanOnc_v1_BIUU | Scaffold | 15.01.19 | Broad Institute | 62836 | 116574 |
| HLpanOnc2 | Panthera onca | jaguar | | 9690 | Mammalia; Theria; Euth | DNA Zoo Consortium | DNA Zoo Consortium | | | 08.08.20 | | 50688 | 132627732 |
| HLpanOnca3A | Panthera onca | Jaguar | | 9690 | Mammalia; Theria; Euth | GCA_046562875.1 | NCBI | mPanOnc1 haplotype 2 | Chromosome | 08.01.25 | Genomics of Brazilian Biodiv | 42469011 | 148260853 |
| HLpanPar2 | Panthera pardus | leopard | Leo pardus | 9691 | Mammalia; Theria; Euth | GCA_024362965.1 | NCBI | ASM2436296v1 | Scaffold | 21.07.22 | Stanford University | 22236240 | 126810544 |
| HLpanTig3 | Panthera tigris | tiger | Felis tigris | 9694 | Mammalia; Theria; Euth | GCF_018350195.1 | NCBI | P.tigris_Pti1_mat1.1 | Chromosome | 13.05.21 | Texas A&M University | 74391967 | 146942463 |
| HLpanUnc1 | Panthera uncia | snow leopard | Uncia uncia,Felis u | 29064 | Mammalia; Theria; Euth | DNA Zoo Consortium | DNA Zoo Consortium | | | 12.02.21 | | 64649 | 141103905 |
| HLpanUnci2 | Panthera uncia | Snow leopard | Uncia uncia,Felis u | 29064 | Mammalia; Theria; Euth | GCA_048603155.1 | NCBI | ASM4860315v1 | Chromosome | 18.03.25 | Institute of Zoology, Chinese | 107742994 | 147847344 |
| HLpanHodg2 | Pantholops hodgsonii | Chiru | Tibetan antelope,Pa | 59538 | Mammalia; Theria; Euth | GCA_040182635.1 | NCBI | NWIPB_Pahodg_1.0 | Chromosome | 17.06.24 | Northwest Institute of Platea | 84561976 | 92232156 |
| panHod1 | Pantholops hodgsonii | chiru | Tibetan antelope,Pa | 59538 | Mammalia; Theria; Euth | GCF_000400835.1 | NCBI | PHO1.0 | Scaffold | 28.05.13 | BGI | 18674 | 2772860 |
| HLpapAnu5 | Papio anubis | olive baboon | Papio hamadryas a | 9555 | Mammalia; Theria; Euth | GCA_008728515.1 | NCBI | Panubis1.0 | Chromosome | 02.10.19 | University of California, San | 1464978 | 140274886 |
| HLpapAnu6 | Papio anubis | olive baboon | Papio hamadryas d | 9555 | Mammalia; Theria; Euth | GCA_008728515.2 | NCBI | Panubis1.1 | Chromosome | 27.04.22 | University of California, San | 1465768 | 140185856 |
| HLpapHam2 | Papio hamadryas | hamadryas baboon | red baboon,sacred | 9557 | Mammalia; Theria; Euth | GCA_023781915.1 | NCBI | ASM2378191v1 | Contig | 17.06.22 | BGI-Shenzhen | 24989958 | 24989958 |
| HLpapPap1 | Papio papio | Guinea baboon | Papio cynocephalu | 100937 | Mammalia; Theria; Euth | DNA Zoo Consortium | DNA Zoo Consortium | | | 12.07.22 | | 44495 | 116598389 |
| HLparHer1 | Paradoxurus hermaphroditus | Asian palm civet | | 71117 | Mammalia; Theria; Euth | GCA_004024585.1 | NCBI | ParHer_v1_BIUU | Scaffold | 15.01.19 | Broad Institute | 62870 | 71823 |
| HLpedCap1 | Pedetes capensis | springhare | springhaas,spring h | 10023 | Mammalia; Theria; Euth | GCA_007922755.1 | NCBI | PedCap_v1_BIUU | Scaffold | 08.08.19 | Broad Institute | 54009 | 74432 |
| HLpedCape2A | Pedetes capensis | Springhare | Yerbua capensis,sp | 10023 | Mammalia; Theria; Euth | GCA_062014569.1 | NCBI | mPedCap2.hap1 | Chromosome | 02.10.26 | Vertebrate Genomes Project | 57898436 | 217223462 |
| HLpekPenn1 | Pekania pennanti | Fisher | Martes pennanti | 76720 | Mammalia; Theria; Euth | GCA_047676605.1 | NCBI | ppen.pseudohap2.1 | Scaffold | 11.02.25 | Institute for Molecular and C | 235072 | 67201812 |
| HLpepEle1 | Peponocephala electra | melon-headed whale | | 103596 | Mammalia; Theria; Euth | DNA Zoo Consortium | DNA Zoo Consortium | | | 28.08.20 | | 84444 | 102795557 |
| HLpepElec2A | Peponocephala electra | Melon-headed whale | Lagenorhynchus el | 103596 | Mammalia; Theria; Euth | GCA_051427945.1 | NCBI | mPepEle1.hap1 | Chromosome | 21.07.25 | Vertebrate Genomes Project | 57154926 | 110605234 |
| HLperGunn1 | Perameles gunnii | Eastern barred bandicoot | | 37737 | Mammalia; Theria; Meta | GCA_056321495.1 | NCBI | mPerGun1.2_20251003 | Chromosome | 25.03.26 | University of Sydney | 2668961 | 722434515 |
| HLperLonPac2 | Perognathus longimembris pac | Pacific pocket mouse | Otognosis longimer | 214514 | Mammalia; Theria; Euth | GCF_023159225.1 | NCBI | ASM2315922v1 | Chromosome | 27.04.22 | San Diego Zoo Wildlife Allian | 7389774 | 72679016 |
| HLperCal2 | Peromyscus californicus insign | California mouse | Peromyscus califor | 564181 | Mammalia; Theria; Euth | GCA_007827085.2 | NCBI | ASM782708v2 | Scaffold | 25.03.20 | University of Maryland | 32644 | 113663737 |
| HLperCalIns3 | Peromyscus californicus insign | California mouse | Mus californicus,Pe | 564181 | Mammalia; Theria; Euth | GCF_007827085.1 | NCBI | ASM782708v3 | Scaffold | 27.04.22 | University of Maryland | 8224858 | 115047232 |
| HLperCri1 | Peromyscus crinitus | canyon mouse | | 144753 | Mammalia; Theria; Euth | DNA Zoo Consortium | DNA Zoo Consortium | | | 10.09.20 | | 138137 | 97468232 |
| HLperEre1 | Peromyscus eremicus | cactus mouse | | 42410 | Mammalia; Theria; Euth | GCA_902702925.1 | NCBI | Peer1.7.4 | Scaffold | 26.11.19 | UNIVERSITY OF NEW HAM | 64291 | 119957392 |
| HLperErem2 | Peromyscus eremicus | Cactus mouse | Hesperomys eremi | 42410 | Mammalia; Theria; Euth | GCF_949786415.1 | NCBI | PerEre_H2_v1 | Chromosome | 08.04.23 | EMBL-EBI, WELLCOME TR | 1332236 | 97176920 |
| HLperGossAll1A | Peromyscus gossypinus allapa | Cotton mouse | Hesperomys gossy | 3701075 | Mammalia; Theria; Euth | GCA_057877385.1 | NCBI | mPerGos1.hap1 | Chromosome | 03.06.26 | Vertebrate Genomes Project | 63268899 | 122050589 |
| HLperKeen1 | Peromyscus keeni | Northwestern deer mouse | Sitomys keeni,Perc | 273385 | Mammalia; Theria; Euth | GCA_058129255.1 | NCBI | mPerKee1_p1.1 | Scaffold | 09.06.26 | Canada's national platform f | 34347758 | 110760563 |
| HLperLeu1 | Peromyscus leucopus | white-footed mouse | | 10041 | Mammalia; Theria; Euth | GCA_004664715.1 | NCBI | Pero_0.1 | Scaffold | 05.04.19 | University of California Irvine | 4102727 | 4476954 |
| HLperManBai2 | Peromyscus maniculatus baird | prairie deer mouse | North American dee | 230844 | Mammalia; Theria; Euth | GCA_003704035.1 | NCBI | HU_Pman_2.1 | Chromosome | 01.11.18 | Harvard University / Howard | 30111 | 115033041 |
| HLperManiBai4 | Peromyscus maniculatus baird | Prairie deer mouse | Hesperomys manic | 230844 | Mammalia; Theria; Euth | GCF_049852395.1 | NCBI | HU_Pman_BW_mat_3.1 | Chromosome | 22.04.25 | Harvard University | 32642229 | 122208007 |
| HLperManSon3 | Peromyscus maniculatus sono | North American deer mouse | | 372063 | Mammalia; Theria; Euth | GCA_026229955.1 | NCBI | mPerMan1.0.p | Scaffold | 14.11.22 | UCLA | 10714300 | 43824230 |
| HLperNas1 | Peromyscus nasutus | northern rock mouse | | 97212 | Mammalia; Theria; Euth | DNA Zoo Consortium | DNA Zoo Consortium | | | 10.09.20 | | 19865 | 98054690 |
| HLperPol1 | Peromyscus polionotus subgris | oldfield mouse | | 369710 | Mammalia; Theria; Euth | GCA_003704135.2 | NCBI | HU_Ppol_1.3.3 | Chromosome | 26.04.19 | Harvard University / Howard | 13217 | 117603569 |
| HLpetBrevPap1 | Petaurus breviceps papuanus | Sugar glider | Australian sugar gli | 3040969 | Mammalia; Theria; Meta | GCF_028583685.1 | NCBI | PetGlider_PUasm1.0 | Scaffold | 10.02.23 | Princeton University | 69635 | 28187009 |
| HLpetTyp1 | Petromus typicus | dassie-rat | Dassie rat | 10183 | Mammalia; Theria; Euth | GCA_004026965.1 | NCBI | PetTyp_v1_BIUU | Scaffold | 16.01.19 | Broad Institute | 29916 | 35766 |
| HLphaAfr1 | Phacochoerus africanus | Common warthog | warthog | 41426 | Mammalia; Theria; Euth | GCA_016906955.1 | NCBI | ROS_Pafr_v1 | Chromosome | 19.02.21 | The Roslin Institute | 10602503 | 141887063 |
| HLphaGym1 | Phalanger gymnotis | ground cuscus | | 65615 | Mammalia; Theria; Meta | GCA_028646595.1 | DNA Zoo Consortium | | | 24.08.20 | | 27735 | 353051754 |
| HLphaCine3 | Phascolarctos cinereus | Koala | Lipurus cinereus | 38626 | Mammalia; Theria; Meta | GCA_003287225.2 | NCBI | phaCin_HiC | Scaffold | 12.12.22 | The Earlham Institute | 11399805 | 428240489 |
| HLmanTri1 | Phataginus tricuspis | Tree pangolin | Manis tricuspis | 358128 | Mammalia; Theria; Euth | GCA_004765945.1 | NCBI | ManTri_v1_BIUU | Scaffold | 09.04.19 | Broad Institute | 23755 | 25241 |
| HLphaTri2 | Phataginus tricuspis | Tree pangolin | Manis tricuspis | 358128 | Mammalia; Theria; Euth | DNA Zoo Consortium | DNA Zoo Consortium | | | 05.07.20 | | 110271 | 46351422 |
| HLphiMax1 | Philantomba maxwellii | Maxwells duiker | Cephalophus maxw | 907741 | Mammalia; Theria; Euth | GCA_006410695.1 | NCBI | MXD | Scaffold | 24.06.19 | Northwestern Polytechnical | 11377 | 383899 |
| HLphoLar1 | Phoca largha | spotted seal | | 39090 | Mammalia; Theria; Euth | DNA Zoo Consortium | DNA Zoo Consortium | | | 11.04.21 | | 55127 | 142074308 |
| HLphoLarg2 | Phoca largha | Spotted seal | | 39090 | Mammalia; Theria; Euth | GCA_061547645.1 | NCBI | Phoca_largha_LI1_v1 | Chromosome | 21.09.26 | Liaoning Ocean and Fisherie | 188382636 | 188382636 |

### Supplementary Table 7: Mammalian genomes aligned to the human, mouse, rat, naked mole rat, and Masai giraffe T2T assemblies.

Reference species are in bold.

| Assembly name | Species | Common name | Other species names | Species Taxonomy ID | Taxonomic Lineage | NCBI accession | Source of assembly | NCBI assembly name | NCBI assembly status | Submission date | Submitter organization | contig N50 (bp) | scaffold N50 (bp) |
|---|---|---|---|---|---|---|---|---|---|---|---|---|---|
| HLphoVit1 | Phoca vitulina | harbor seal | | 9720 | Mammalia; Theria; Euth | GCA_004348235.1 | NCBI | GSC_HSeal_1.0 | Scaffold | 11.02.19 | Canada's Genome Enterpris | 283887 | 41024070 |
| HLphoVitu2A | Phoca vitulina | Harbor seal | | 9720 | Mammalia; Theria; Euth | GCA_988265205.1 | NCBI | mPhoVit2.hap1.1 | Chromosome | 14.09.26 | WELLCOME SANGER INST | 93764544 | 155348159 |
| HLphoPho3 | Phocoena phocoena | harbor porpoise | Delphinus phocoen | 9742 | Mammalia; Theria; Euth | GCA_963924675.1 | NCBI | mPhoPho1.1 | Chromosome | 29.01.24 | WELLCOME SANGER INST | 3726689 | 110192646 |
| HLphoSin1 | Phocoena sinus | vaquita | | 42100 | Mammalia; Theria; Euth | GCA_008692025.1 | NCBI | mPhoSin1.pri | Chromosome | 26.09.19 | Vertebrate Genomes Project | 20218762 | 115469292 |
| HLphoRob1 | Phodopus roborovskii | desert hamster | | 109678 | Mammalia; Theria; Euth | GCA_943737965.1 | NCBI | PHOROB | Contig | 01.07.22 | FREIE UNIVERSITAET BER | 25775705 | 25775705 |
| HLphoSun2 | Phodopus sungorus | winter white dwarf hamster | | 10044 | Mammalia; Theria; Euth | GCA_030556225.1 | NCBI | Psun-UiT-1 | Scaffold | 31.07.23 | UiT: The Arctic University of | 55879606 | 55879606 |
| HLphyDis3 | Phyllostomus discolor | pale spear-nosed bat | | 89673 | Mammalia; Theria; Euth | GCA_014049915.1 | NCBI, Bat1K | | | 28.04.19 | | 15176516 | 171075004 |
| HLphyDisc4 | Phyllostomus discolor | Pale spear-nosed bat | | 89673 | Mammalia; Theria; Euth | GCF_004126475.2 | NCBI | mPhyDis1.pri.v3 | Chromosome | 12.05.20 | Vertebrate Genomes Project | 6892556 | 171742863 |
| HLphyHast2 | Phyllostomus hastatus | Greater spear-nosed bat | Vespertilio hastatus | 9423 | Mammalia; Theria; Euth | GCF_019186645.2 | NCBI | TTU_PhHast_1.1 | Scaffold | 09.07.21 | Texas Tech University | 31525663 | 39158280 |
| HLphyHas1 | Phyllostomus hastatus | greater spear-nosed bat | | 9423 | Mammalia; Theria; Euth | GCA_985614985.1 | Bat1K 21 Families project; Morales et al. Nature 2026 | | | 16.04.21 | | 48064458 | 169628750 |
| HLphyVac1 | Phyllotis vaccarum | Punta de Vaca leaf-eared mouse | Phyllotis xanthopyg | 2804059 | Mammalia; Theria; Euth | GCA_033318265.1 | NCBI | ASM3331826v1 | Scaffold | 03.11.23 | University of Montana | 23200210 | 147873771 |
| HLphyCat2 | Physeter macrocephalus | sperm whale | Physeter catodon | 9755 | Mammalia; Theria; Euth | GCA_002837175.2 | NCBI | ASM283717v2 | Chromosome | 08.03.19 | BGI | 42542 | 122182240 |
| HLphyMacr3A | Physeter macrocephalus | Sperm whale | Physeter catodon | 9755 | Mammalia; Theria; Euth | GCA_978012005.1 | NCBI | mPhyCat2.hap1.1 | Chromosome | 01.02.26 | WELLCOME SANGER INST | 43408382 | 120321103 |
| HLpilTep2 | Piliocolobus tephrosceles | Ugandan red Colobus | Procolobus badius | 591936 | Mammalia; Theria; Euth | GCA_002776525.3 | NCBI | ASM277652v3 | Chromosome | 12.12.19 | University of Oregon | 98446 | 131283114 |
| HLpipAbr1 | Pipistrellus abramus | Japanese house bat | Pipistrellys abramu | 105295 | Mammalia; Theria; Euth | GCA_044885105.1 | NCBI | ASM4488510v1 | Chromosome | 13.11.24 | East China Normal Universit | 60509936 | 184650038 |
| HLpipHan1 | Pipistrellus hanaki | Hanakis dwarf bat | | 412090 | Mammalia; Theria; Euth | GCA_964339955.1 | NCBI | mPipHan1.1 | Chromosome | 14.11.24 | Genoscope CEA | 48700701 | 89115682 |
| HLpipJav1 | Pipistrellus javanicus | Javan pipistrelle | Scotophilus javanic | 258947 | Mammalia; Theria; Euth | Sciencedb https://doi.org | Sciencedb https://doi.org/10.57760/sciencedb.11285 | | | 26.12.24 | | 19989 | 2972882 |
| HLpipKuh2 | Pipistrellus kuhlii | Kuhls pipistrelle | Pipistrellus kuhli | 59472 | Mammalia; Theria; Euth | GCA_014108245.1 | NCBI, Bat1K | | | 16.04.19 | | 10239182 | 80237350 |
| HLpipNat1A | Pipistrellus nathusii | Nathusiuss pipistrelle | Pipistrellus nathusi | 59473 | Mammalia; Theria; Euth | GCA_963693515.1 | NCBI, Camila Mazzoni | | | 14.10.23 | | 17739480 | 97242187 |
| HLpipNat1B | Pipistrellus nathusii | Nathusiuss pipistrelle | Pipistrellus nathusi | 59473 | Mammalia; Theria; Euth | GCA_963693525.1 | NCBI, Camila Mazzoni | | | 14.10.23 | | 19092895 | 86738551 |
| HLpipNath2A | Pipistrellus nathusii | Nathusiuss pipistrelle | Vespertilio nathusii | 59473 | Mammalia; Theria; Euth | GCA_964656225.2 | NCBI | mPipNat1.hap1.2 | Chromosome | 07.05.25 | WELLCOME SANGER INST | 25164913 | 89973277 |
| HLpipPip1 | Pipistrellus pipistrellus | common pipistrelle | Vespertilio pipistrell | 59474 | Mammalia; Theria; Euth | GCA_004026625.1 | NCBI | PipPip_v1_BIUU | Scaffold | 16.01.19 | Broad Institute | 26707 | 33992 |
| HLpipPip2 | Pipistrellus pipistrellus | common pipistrelle | Vespertilio pipistrell | 59474 | Mammalia; Theria; Euth | GCA_903992545.1 | NCBI | mPipPip1.1 | Chromosome | 06.08.20 | SC | 4446752 | 94929986 |
| HLpipPipi3A | Pipistrellus pipistrellus | Common pipistrelle | Vespertilio pipistrell | 59474 | Mammalia; Theria; Euth | GCA_965203405.2 | NCBI | mPipPip2.hap1.2 | Chromosome | 09.04.25 | WELLCOME SANGER INST | 18707992 | 92154671 |
| HLpipPipi3B | Pipistrellus pipistrellus | Common pipistrelle | Vespertilio pipistrell | 59474 | Mammalia; Theria; Euth | GCA_965204225.2 | NCBI | mPipPip2.hap2.2 | Scaffold | 09.04.25 | WELLCOME SANGER INST | 26588741 | 88235013 |
| HLpipPyg1 | Pipistrellus pygmaeus | soprano pipistrelle | Vespertilio pygmae | 246814 | Mammalia; Theria; Euth | GCA_949987585.1 | NCBI | mPipPyg2.1 | Chromosome | 01.05.23 | WELLCOME SANGER INST | 54047000 | 89507134 |
| HLpitMit1 | Pithecia mittermeieri | Mittermeiers Tapajos saki | | 2946517 | Mammalia; Theria; Euth | GCA_963574975.1 | NCBI | PGDP_PitMit | Scaffold | 02.11.23 | IBE(CSIC-UNIVERSITAT PO | 46168 | 46168 |
| HLpitPit1 | Pithecia pithecia | white-faced saki | Guianan saki | 43777 | Mammalia; Theria; Euth | GCA_004026645.1 | NCBI | PitPit_v1_BIUU | Scaffold | 16.01.19 | Broad Institute | 63292 | 83104 |
| HLpitPit2 | Pithecia pithecia | white-faced saki | Guianan saki | 43777 | Mammalia; Theria; Euth | GCA_023779675.1 | NCBI | ASM2377967v1 | Contig | 17.06.22 | BGI-Shenzhen | 10867430 | 10867430 |
| HLpitVan1 | Pithecia vanzolinii | Vanzolinis bald-faced saki | | 2946519 | Mammalia; Theria; Euth | GCA_963574005.1 | NCBI | PGDP_PitVan | Scaffold | 01.11.23 | IBE(CSIC-UNIVERSITAT PO | 44982 | 44982 |
| HLplaGan1 | Platanista gangetica | Ganges River dolphin | | 118798 | Mammalia; Theria; Euth | GCA_017311385.1 | NCBI | HRRL_Platanista_gangetica | Contig | 09.03.21 | Chittagong Veterinary and A | 3092 | 3092 |
| HLplaGang2 | Platanista gangetica | Ganges River dolphin | Delphinus gangetic | 118798 | Mammalia; Theria; Euth | GCA_054084255.1 | NCBI | GACMC_Pgan | Scaffold | 18.12.25 | Wildlife Institute of India | 91134 | 116082929 |
| HLplaMin1 | Platanista minor | Indus River dolphin | Platanista gangetic | 48752 | Mammalia; Theria; Euth | GCA_004363435.1 | NCBI | PlaMin_v1_BIUU | Scaffold | 22.03.19 | Broad Institute | 20879 | 23933 |
| HLplaGui1A | Platyrrhinus guianensis | Guianan broad-nosed bat | | 1505192 | Mammalia; Theria; Euth | GCA_985607425.1 | Bat1K 21 Families project; Morales et al. Nature 2026 | | | 01.11.23 | | 59399000 | 153352154 |
| HLplaHell1A | Platyrrhinus helleri | Hellers broad-nosed bat | Vampyrops helleri | 27658 | Mammalia; Theria; Euth | GCA_051107505.1 | NCBI | mPlaHel1.hap1 | Chromosome | 26.06.25 | Bat1K Project | 49393690 | 159727393 |
| HLplaHell1B | Platyrrhinus helleri | Hellers broad-nosed bat | Vampyrops helleri | 27658 | Mammalia; Theria; Euth | GCA_051107545.1 | NCBI | mPlaHel1.hap2 | Chromosome | 26.06.25 | Bat1K Project | 47571643 | 157586635 |
| HLpleAur1 | Plecotus auritus | brown big-eared bat | Vespertilio auritus | 61862 | Mammalia; Theria; Euth | GCA_963455305.1 | NCBI | mPleAur1.1 | Chromosome | 20.09.23 | WELLCOME SANGER INST | 2948753 | 186501726 |
| HLpleAur2 | Plecotus auritus | brown big-eared bat | Vespertilio auritus | 61862 | Mammalia; Theria; Euth | Sciencedb https://doi.org | Sciencedb https://doi.org/10.57760/sciencedb.11285 | | | 23.12.24 | | 45177 | 169840672 |
| HLpleBer1 | Plecturocebus bernhardi | Prince Bernhards titi | Callicebus bernhard | 1812036 | Mammalia; Theria; Euth | GCA_963574705.1 | NCBI | PGDP_PleBer | Scaffold | 02.11.23 | IBE(CSIC-UNIVERSITAT PO | 48015 | 48015 |
| HLpleBru1 | Plecturocebus brunneus | Brown titi | Callicebus brunneu | 1812042 | Mammalia; Theria; Euth | GCA_963573885.1 | NCBI | PGDP_PleBru | Scaffold | 02.11.23 | IBE(CSIC-UNIVERSITAT PO | 52164 | 52164 |
| HLpleCal1 | Plecturocebus caligatus | Chestnut-bellied titi | Callicebus caligatus | 867332 | Mammalia; Theria; Euth | GCA_963575255.1 | NCBI | PGDP_PleCal | Scaffold | 01.11.23 | IBE(CSIC-UNIVERSITAT PO | 50972 | 50975 |
| HLpleCin1 | Plecturocebus cinerascens | Ashy titi | Callicebus cinerasc | 1812037 | Mammalia; Theria; Euth | GCA_963573415.1 | NCBI | PGDP_PleCin | Scaffold | 01.11.23 | IBE(CSIC-UNIVERSITAT PO | 46753 | 46753 |
| HLpleCup1 | Plecturocebus cupreus | Coppery titi | Callicebus cupreus | 202457 | Mammalia; Theria; Euth | GCA_040437455.1 | NCBI | PleCup_hybrid | Chromosome | 02.07.24 | Arizona State University | 16955781 | 130776705 |
| HLpleDon1 | Plecturocebus donacophilus | Bolivian titi | white-eared titi,Call | 230833 | Mammalia; Theria; Euth | GCA_004027715.1 | NCBI | CalDon_v1_BIUU | Scaffold | 16.01.19 | Broad Institute | 41149 | 46445 |
| HLpleDub1 | Plecturocebus dubius | Primates | | 2946520 | Mammalia; Theria; Euth | GCA_963575235.1 | NCBI | PGDP_PleDub | Scaffold | 01.11.23 | IBE(CSIC-UNIVERSITAT PO | 48896 | 48896 |
| HLpleGro1 | Plecturocebus grovesi | Alta Floresta titi monkey | Plecturocebus sp. r | 2488670 | Mammalia; Theria; Euth | GCA_963574625.1 | NCBI | PGDP_PleGro | Scaffold | 01.11.23 | IBE(CSIC-UNIVERSITAT PO | 58159 | 58159 |
| HLpleHof1 | Plecturocebus hoffmannsi | Hoffmanns titi | Callicebus hoffman | 78255 | Mammalia; Theria; Euth | GCA_963575245.1 | NCBI | PGDP_PleHof | Scaffold | 01.11.23 | IBE(CSIC-UNIVERSITAT PO | 46107 | 46114 |
| HLpleMil1 | Plecturocebus miltoni | Miltons titi | Callicebus miltoni | 1812038 | Mammalia; Theria; Euth | GCA_963575275.1 | NCBI | PGDP_PleMil | Scaffold | 01.11.23 | IBE(CSIC-UNIVERSITAT PO | 54303 | 54303 |
| HLpleMol1 | Plecturocebus moloch | Red-bellied titi | Dusky titi,Callicebu | 9523 | Mammalia; Theria; Euth | GCA_963574105.1 | NCBI | PGDP_PleMol | Scaffold | 01.11.23 | IBE(CSIC-UNIVERSITAT PO | 61113 | 61113 |
| HLponAbe4 | Pongo abelii | Sumatran orangutan | Orangutan,Pongo p | 9601 | Mammalia; Theria; Euth | GCA_028885655.2 | NCBI | | | 09.12.23 | | 146197178 | 146197178 |
| ponAbe3 | Pongo abelii | Sumatran orangutan | orang utan,Pongo p | 9601 | Mammalia; Theria; Euth | GCF_002880775.1 | NCBI | Susie_PABv2 | Chromosome | 19.01.18 | University of Washington | 11074009 | 98475126 |
| HLponPyg1 | Pongo pygmaeus | Bornean orangutan | orang utan,Orangu | 9600 | Mammalia; Theria; Euth | GCA_023767775.1 | NCBI | ASM2376777v1 | Scaffold | 17.06.22 | BGI-Shenzhen | 15810633 | 15810633 |
| HLponPyg2 | Pongo pygmaeus | Bornean orangutan | orang utan,Simia p | 9600 | Mammalia; Theria; Euth | GCA_028885625.2 | NCBI | | | 12.01.24 | | 140592248 | 143261986 |
| HLponBla1 | Pontoporia blainvillei | franciscana | | 48723 | Mammalia; Theria; Euth | GCA_011754075.1 | NCBI | ASM1175407v1 | Scaffold | 25.03.20 | Universidade do Vale do Itaj | 5888 | 6929 |
| HLponBlai2A | Pontoporia blainvillei | Franciscana | Delphinus blainville | 48723 | Mammalia; Theria; Euth | GCA_987193245.1 | NCBI | mPonBla1.hap1 | Chromosome | 01.09.26 | instituto tecnologico vale | 20985247 | 116384365 |
| HLpotGil1 | Potorous gilbertii | Gilberts potoroo | Potorous gilberti | 173936 | Mammalia; Theria; Meta | GCA_028658325.1 | DNA Zoo Consortium | | | 14.07.22 | | 45777 | 557804701 |
| HLpotFla1 | Potos flavus | kinkajou | | 29067 | Mammalia; Theria; Euth | DNA Zoo Consortium | DNA Zoo Consortium | | | 10.07.20 | | 64392 | 121721779 |
| HLpriBen2 | Prionailurus bengalensis | leopard cat | Felis bengalensis | 37029 | Mammalia; Theria; Euth | GCF_016509475.1 | NCBI | Fcat_Pben_1.1_paternal_pri | Chromosome | 06.01.21 | Texas A&M University | 82622880 | 148587958 |
| HLpriIri1 | Prionailurus iriomotensis | Iriomote cat | Mayailurus iriomote | 37030 | Mammalia; Theria; Euth | GCA_018403415.1 | NCBI | P_iriomotensis_scaffold_01 | Scaffold | 31.03.21 | Environmental Genomics Of | 27846 | 102082 |

### Supplementary Table 7: Mammalian genomes aligned to the human, mouse, rat, naked mole rat, and Masai giraffe T2T assemblies.

Reference species are in bold.

| Assembly name | Species | Common name | Other species names | Species Taxonomy ID | Taxonomic Lineage | NCBI accession | Source of assembly | NCBI assembly name | NCBI assembly status | Submission date | Submitter organization | contig N50 (bp) | scaffold N50 (bp) |
|---|---|---|---|---|---|---|---|---|---|---|---|---|---|
| HLpriViv3 | Prionailurus viverrinus | fishing cat | Felis viverrina | 61388 | Mammalia; Theria; Euth | GCF_022837055.1 | NCBI | UM_Priviv_1.0 | Chromosome | 08.04.22 | University of Missouri | 68766634 | 144906162 |
| HLpriPard1 | Prionodon pardicolor | Spotted linsang | | 205655 | Mammalia; Theria; Euth | GCA_062053320.1 | NCBI | ASM62053320v1 | Contig | 21.10.26 | Shaanxi Normal University | 71440762 | 71440762 |
| HLproPrz1 | Procapra przewalskii | Przewalskis gazelle | | 157668 | Mammalia; Theria; Euth | GCA_006410515.1 | NCBI | PLG | Scaffold | 24.06.19 | Northwestern Polytechnical | 10405 | 5522907 |
| HLproCap3 | Procavia capensis | Cape rock hyrax | large-toothed rock | 9813 | Mammalia; Theria; Euth | GCA_004026925.2 | NCBI | ProCapCap_v2_BIUU_UCD | Scaffold | 15.07.19 | Broad Institute | 38095 | 9071062 |
| HLproCap4 | Procavia capensis | Cape rock hyrax | large-toothed rock | 9813 | Mammalia; Theria; Euth | DNA Zoo Consortium | DNA Zoo Consortium | | | 05.03.21 | | 29499 | 133724184 |
| HLproLot1 | Procyon lotor | raccoon | northern raccoon | 9654 | Mammalia; Theria; Euth | DNA Zoo Consortium | DNA Zoo Consortium | | | 03.09.20 | | 33842 | 114539748 |
| HLproLoto2 | Procyon lotor | Raccoon | northern raccoon,U | 9654 | Mammalia; Theria; Euth | GCA_055474045.1 | NCBI | P.lotor_Micro_v1.0 | Chromosome | 24.02.26 | The Hospital for Sick Childre | 34520054 | 142471341 |
| HLproSim1 | Prolemur simus | greater bamboo lemur | Hapalemur simus,b | 1328070 | Mammalia; Theria; Euth | GCA_003258685.1 | NCBI | Prosim_1.0 | Scaffold | 20.06.18 | Henry Doorly Zoo & Aquariu | 47757 | 2710671 |
| HLproCoq2 | Propithecus coquereli | Coquerels sifaka | Propithecus verrea | 379532 | Mammalia; Theria; Euth | DNA Zoo Consortium | DNA Zoo Consortium | | | 02.02.21 | | 15309 | 148766566 |
| HLproCriCri1 | Proteles cristata cristata | aardwolf | Proteles cristatus | 2793304 | Mammalia; Theria; Euth | GCA_017311185.1 | NCBI | Proteles_cristatus_TS307_1 | Scaffold | 09.03.21 | CNRS | 1258344 | 1308801 |
| HLpsaObe1 | Psammomys obesus | fat sand rat | | 48139 | Mammalia; Theria; Euth | GCA_002215935.2 | NCBI | ASM221593v2 | Scaffold | 10.02.20 | Department of Zoology, Univ | 76389 | 10472398 |
| HLpseOcc1 | Pseudocheirus occidentalis | Western ringtail oppossum | Pseudocheirus pere | 656515 | Mammalia; Theria; Meta | GCA_028646575.1 | DNA Zoo Consortium | | | 15.09.20 | | 24154 | 213462136 |
| HLpseCor1 | Pseudochirops corinnae | golden ringtail possum | | 65629 | Mammalia; Theria; Meta | GCA_028646515.1 | DNA Zoo Consortium | | | 07.09.20 | | 26628 | 209248263 |
| HLpseCup1 | Pseudochirops cupreus | coppery ringtail possum | Pseudocheirus cup | 37702 | Mammalia; Theria; Meta | GCA_028627135.1 | DNA Zoo Consortium | | | 15.09.20 | | 27606 | 425237964 |
| HLpseNaya1 | Pseudois nayaur | Bharal | Himalayan blue she | 59542 | Mammalia; Theria; Euth | GCA_003182575.1 | NCBI | ASM318257v1 | Scaffold | 31.05.18 | Northwest A&F University | 20979 | 21385 |
| HLpseDes1 | Pseudomys desertor | brown desert mouse | | 221914 | Mammalia; Theria; Euth | DNA Zoo Consortium | DNA Zoo Consortium | | | 11.04.21 | | 536677 | 103158894 |
| HLpseFum1 | Pseudomys fumeus | smoky mouse | | 442609 | Mammalia; Theria; Euth | DNA Zoo Consortium | DNA Zoo Consortium | | | 12.10.24 | | 35900 | 72176581 |
| HLpseCra1 | Pseudorca crassidens | false killer whale | Pseudoorca crassic | 82174 | Mammalia; Theria; Euth | CNGB Sequence Archiv | CNGB Sequence Archive | | | 16.10.21 | | 286038 | 32497177 |
| HLpseCra2A | Pseudorca crassidens | False killer whale | Phocoena crasside | 82174 | Mammalia; Theria; Euth | GCF_039906515.1 | NCBI | mPseCra1.hap1 | Chromosome | 31.05.24 | Vertebrate Genomes Project | 58817648 | 110095734 |
| HLpseNghe1 | Pseudoryx nghetinhensis | Saola | | 97363 | Mammalia; Theria; Euth | GCA_050436925.1 | NCBI | ASM5043692v1 | Scaffold | 19.05.25 | University of copenhagen | 97716 | 78206318 |
| HLpteVola1 | Pteromys volans | Siberian flying squirrel | Sciurus volans | 55152 | Mammalia; Theria; Euth | GCA_051107445.1 | NCBI | Uoulu_pteVol_1.0 | Chromosome | 26.06.25 | University of Oulu | 60698384 | 157387023 |
| HLpteDav1 | Pteronotus davyi | Davys naked-backed bat | Pteronotus davyii | 94956 | Mammalia; Theria; Euth | GCA_058219175.1 | NCBI, Huabin Zhao | | | 16.08.24 | | 21078933 | 178115082 |
| HLpteMes1 | Pteronotus mesoamericanus | Mesoamerican mustached bat | Pteronotus mesoar | 1884717 | Mammalia; Theria; Euth | GCA_021234165.1 | NCBI, https://www.biorxiv.org/content/10.1101/2020.09.09.290502 | | | 09.12.21 | | 31480947 | 31480947 |
| HLpteMeso2 | Pteronotus mesoamericanus | Mesoamerican Common Mustach | Pteronotus parnelli | 1884717 | Mammalia; Theria; Euth | GCA_056363955.1 | NCBI | mPteMes1.pri | Chromosome | 27.03.26 | Bat1K Project | 55023364 | 181924859 |
| HLptePar2 | Pteronotus parnellii | Parnells mustached bat | | 59476 | Mammalia; Theria; Euth | Dryad https://doi.org/10. | Dryad https://doi.org/10.5061/dryad.0k6djh9z1 | | | 18.02.22 | | 1927 | 77454 |
| HLpteParMex3 | Pteronotus parnellii mexicanus | Parnells mustached bat | Pteronotus mexicar | 1884721 | Mammalia; Theria; Euth | GCA_036768555.1 | NCBI | ASM3676855v1 | Scaffold | 22.02.24 | INSTITUTO POLITECNICO | 3693 | 29736806 |
| HLpteBra2 | Pteronura brasiliensis | giant otter | | 9672 | Mammalia; Theria; Euth | DNA Zoo Consortium | DNA Zoo Consortium | | | 29.08.20 | | 97105 | 133376390 |
| pteAle1 | Pteropus alecto | black flying fox | | 9402 | Mammalia; Theria; Euth | GCF_000325575.1 | NCBI | ASM32557v1 | Scaffold | 04.12.13 | BGI | 31841 | 15954802 |
| HLpteGig1 | Pteropus medius | Indian flying fox | greater Indian fruit | 143291 | Mammalia; Theria; Euth | GCA_902729225.1 | NCBI | Ma_sr-lr_union100 | Scaffold | 15.04.20 | CIRI-Inserm-U1111 | 255763 | 18871253 |
| HLptePse1 | Pteropus pselaphon | Bonin flying fox | | 1496133 | Mammalia; Theria; Euth | GCA_014363405.1 | NCBI | P_pselaphon_scaffold_01 | Scaffold | 23.08.20 | Environmental Genomics Of | 394964 | 770409 |
| HLptePsel2 | Pteropus pselaphon | Bonin flying fox | | 1496133 | Mammalia; Theria; Euth | GCA_056242155.1 | NCBI | Pteropus_pselaphon_assem | Scaffold | 26.12.25 | National Institute for Environ | 62427956 | 81982708 |
| HLpteRod1 | Pteropus rodricensis | Rodriguez flying fox | | 77216 | Mammalia; Theria; Euth | DNA Zoo Consortium | DNA Zoo Consortium | | | 16.05.22 | | 322735 | 113379815 |
| HLpteRuf1 | Pteropus rufus | Malagasy flying fox | | 196297 | Mammalia; Theria; Euth | GCA_028533765.1 | DNA Zoo Consortium | | | 09.07.20 | | 213552 | 110476781 |
| HLpteRufu2A | Pteropus rufus | Malagasy flying fox | | 196297 | Mammalia; Theria; Euth | GCA_056363885.1 | NCBI | mPteRuf1.hap1 | Chromosome | 27.03.26 | Vertebrate Genomes Project | 50994562 | 120032851 |
| HLpteVam3 | Pteropus vampyrus | large flying fox | | 132908 | Mammalia; Theria; Euth | DNA Zoo Consortium | DNA Zoo Consortium | | | 02.02.21 | | 19141 | 123279187 |
| HLpumCon1 | Puma concolor | puma | Felis concolor,Pant | 9696 | Mammalia; Theria; Euth | GCA_003327715.1 | NCBI | PumCon1.0 | Scaffold | 19.07.18 | Broad Institute | 27187 | 100532876 |
| HLpumConc2A | Puma concolor | Puma | Panthera concolor, | 9696 | Mammalia; Theria; Euth | GCA_028749985.4 | NCBI | mPumCon1.1.hap1 | Chromosome | 04.08.23 | UCLA | 42297498 | 149756039 |
| HLpusCasp1 | Pusa caspica | Caspian seal | Phoca caspica | 693431 | Mammalia; Theria; Euth | GCA_048197345.1 | NCBI | Pca_SM | Scaffold | 27.02.25 | Interdisciplinary Centre of M | 22514 | 45928 |
| HLpusHisp2A | Pusa hispida | Ringed seal | Phoca hispida | 9718 | Mammalia; Theria; Euth | GCA_988323435.1 | NCBI | mPusHis2.hap1.1 | Chromosome | 03.10.26 | WELLCOME SANGER INST | 63400118 | 155691861 |
| HLpusHisBot1 | Pusa hispida botnica | Ringed seal | Phoca hispida,Phoc | 248493 | Mammalia; Theria; Euth | GCA_947044835.1 | NCBI | Baltic ringed seal contig-leve | Scaffold | 02.10.24 | Institute of Biotechnology, U | 154774 | 20988557 |
| HLpusHisSai1 | Pusa saimensis | Ringed seal | Pusa hispida saime | 248495 | Mammalia; Theria; Euth | GCA_947044825.1 | NCBI | Saimaa ringed seal draft ger | Contig | 03.02.23 | Institute of Biotechnology, U | 3664905 | 3664905 |
| HLpusSib1 | Pusa sibirica | Baikal seal | Phoca sibirica | 9719 | Mammalia; Theria; Euth | CNGB Sequence Archiv | CNGB Sequence Archive | | | 16.10.21 | | 191851 | 157524438 |
| HLpygNem1 | Pygathrix nemaeus | Red shanked douc langur | dove langur | 54133 | Mammalia; Theria; Euth | GCA_004024825.1 | NCBI | PygNem_v1_BIUU | Scaffold | 15.01.19 | Broad Institute | 51434 | 68569 |
| HLpygNig1 | Pygathrix nigripes | Black-shanked douc langur | Pygathrix nemaeus | 310352 | Mammalia; Theria; Euth | GCA_023764695.1 | NCBI | ASM2376469v1 | Contig | 17.06.22 | BGI-Shenzhen | 14260291 | 14260291 |
| HLranTarGra2 | Rangifer tarandus granti | reindeer | caribou | 191431 | Mammalia; Theria; Euth | GCA_014898785.1 | NCBI | LSU_RangTar_1.0 | Scaffold | 20.10.20 | Louisiana State University | 231342 | 9347320 |
| HLranTaraPla3 | Rangifer tarandus platyrhynchu | Svalbard reindeer | reindeer,Cervus tar | 3082113 | Mammalia; Theria; Euth | GCA_949782905.1 | NCBI | mRanTar1.h1.1 | Chromosome | 20.04.23 | EBP Norway | 22482685 | 69829200 |
| HLrapCam1 | Raphicerus campestris | steenbok | | 59544 | Mammalia; Theria; Euth | GCA_006410735.1 | NCBI | SNB | Scaffold | 24.06.19 | Northwestern Polytechnical | 25050 | 537161 |
| HLratNor8 | Rattus norvegicus | Norway rat | rat,rats,Rattus sp. s | 10116 | Mammalia; Theria; Euth | GCF_036323735.1 | NCBI | GRCr8 | Chromosome | 31.01.24 | Genome Reference Consort | 64250101 | 137014596 |
| rn7 | Rattus norvegicus | Norway rat | Rattus PC12 clone | 10116 | Mammalia; Theria; Euth | GCF_015227675.2 | NCBI | mRatBN7.2 | Chromosome | 10.11.20 | Wellcome Sanger Institute | 29198295 | 135012528 |
| **HLratNorv9** | **Rattus norvegicus** | **Norway rat** | **Buffalo rat,Wistar** | **10116** | **Mammalia; Theria; Eut** | **GCF_021556685.1** | **NCBI** | **SHRSP_T2T** | **Chromosome** | **21.05.26** | **Inbred Rat Genome Seque** | **131669355** | **144522229** |
| HLratRat7 | Rattus rattus | black rat | Rattus rattoides,roc | 10117 | Mammalia; Theria; Euth | GCA_011064425.1 | NCBI | Rrattus_CSIRO_v1 | Chromosome | 04.03.20 | CSIRO | 1635336 | 158824752 |
| HLredRed1 | Redunca redunca | Bohar reedbuck | | 59556 | Mammalia; Theria; Euth | GCA_006410935.1 | NCBI | BHR | Scaffold | 24.06.19 | Northwestern Polytechnical | 39282 | 423407 |
| HLreiHumu1A | Reithrodontomys humulis | Eastern harvest mouse | Mus humulis | 129430 | Mammalia; Theria; Euth | GCA_062051824.1 | NCBI | mReiHum1.hap1 | Chromosome | 20.10.26 | Vertebrate Genomes Project | 28975159 | 119045352 |
| HLreiMegLon1 | Reithrodontomys megalotis lor | Western harvest mouse | Reithrodon megalo | 3079464 | Mammalia; Theria; Euth | GCA_043882965.1 | NCBI | mReiMeg1.0.p | Scaffold | 25.10.24 | University of California, Sant | 9769554 | 98344793 |
| HLrhaDil1 | Rhabdomys dilectus | mesic four-striped grass rat | | 996586 | Mammalia; Theria; Euth | GCA_019844195.1 | NCBI | ASM1984419v1 | Scaffold | 01.09.21 | University of Pennsylvania | 27270 | 2320431 |
| HLrhaPum1 | Rhabdomys pumilio | Four-striped grass mouse | Mus pumilio | 121573 | Mammalia; Theria; Euth | GCA_030674055.1 | NCBI | PU_Rpum_1.0 | Scaffold | 07.08.23 | Princeton University | 45029 | 83564217 |
| HLrhiUni1 | Rhinoceros unicornis | greater Indian rhinoceros | Indian rhinoceros | 9809 | Mammalia; Theria; Euth | DNA Zoo Consortium | DNA Zoo Consortium | | | 01.09.20 | | 105321 | 56870999 |
| HLrhiAff2 | Rhinolophus affinis | intermediate horseshoe bat | | 59477 | Mammalia; Theria; Euth | GCA_043728065.1 | NCBI, Bat1K | | | 03.10.21 | | 65534120 | 85365043 |
| HLrhiAff4 | Rhinolophus affinis | Intermediate horseshoe bat | | 59477 | Mammalia; Theria; Euth | GCA_040057535.1 | NCBI | ASM4005753v1 | Chromosome | 04.06.24 | Shaanxi Normal University | 201316 | 92909886 |

### Supplementary Table 7: Mammalian genomes aligned to the human, mouse, rat, naked mole rat, and Masai giraffe T2T assemblies.

Reference species are in bold.

| Assembly name | Species | Common name | Other species names | Species Taxonomy ID | Taxonomic Lineage | NCBI accession | Source of assembly | NCBI assembly name | NCBI assembly status | Submission date | Submitter organization | contig N50 (bp) | scaffold N50 (bp) |
|---|---|---|---|---|---|---|---|---|---|---|---|---|---|
| HLrhiBlas1A | Rhinolophus blasii | Blasius horseshoe bat | | 519037 | Mammalia; Theria; Euth | GCA_057428245.1 | NCBI | mRhiBla1.hap1 | Chromosome | 11.05.26 | Bat1K Project | 40789523 | 88727219 |
| HLrhiCliv1A | Rhinolophus clivosus | Geoffroys horseshoe bat | | 59478 | Mammalia; Theria; Euth | GCA_054645015.1 | NCBI | mRhiCli1.hap1 | Chromosome | 22.01.26 | Bat1K Project | 68120538 | 93247554 |
| HLrhiCorn1 | Rhinolophus cornutus | Little Japanese Horseshoe Bat | | 196296 | Mammalia; Theria; Euth | GCA_061612815.1 | NCBI | ASM61612815v1 | Chromosome | 23.09.26 | City University of Hong Kong | 6916377 | 92028938 |
| HLrhiDarl1A | Rhinolophus darlingi | Darlings horseshoe bat | Rhinolophus darling | 49443 | Mammalia; Theria; Euth | GCA_057427945.1 | NCBI | mRhiDar1.hap1 | Chromosome | 11.05.26 | Bat1K Project | 58163572 | 88923239 |
| HLrhiFer5 | Rhinolophus ferrumequinum | greater horseshoe bat | | 59479 | Mammalia; Theria; Euth | GCA_014108255.1 | NCBI, Bat1K | | | 28.04.19 | | 21749602 | 91996154 |
| HLrhiFer6 | Rhinolophus ferrumequinum | greater horseshoe bat | | 59479 | Mammalia; Theria; Euth | GCF_004115265.1 | NCBI | mRhiFer1_v1.p | Chromosome | 16.05.19 | Vertebrate Genomes Project | 31900497 | 88025743 |
| HLrhiLuc5 | Rhinolophus foetidus | Great woolly horseshoe bat | Rhinolophus foetidu | 337453 | Mammalia; Theria; Euth | GCA_985608985.1 | Bat1K 21 Families project; Morales et al. Nature 2026 | | | 03.10.21 | | 32782373 | 186530955 |
| HLrhiHip1A | Rhinolophus hipposideros | Lesser horseshoe bat | Vespertilio hipposid | 77218 | Mammalia; Theria; Euth | GCA_964194185.1 | NCBI | mRhiHip2.hap1.1 | Chromosome | 28.06.24 | WELLCOME SANGER INST | 2014157 | 88364482 |
| HLrhiHip1B | Rhinolophus hipposideros | Lesser horseshoe bat | Vespertilio hipposid | 77218 | Mammalia; Theria; Euth | GCA_964194215.1 | NCBI | mRhiHip2.hap2.1 | Scaffold | 27.06.24 | WELLCOME SANGER INST | 1922115 | 89090646 |
| HLrhiHipp2A | Rhinolophus hipposideros | Lesser horseshoe bat | Vespertilio hipposid | 77218 | Mammalia; Theria; Euth | GCA_964194215.2 | NCBI | mRhiHip2.hap2.2 | Chromosome | 12.04.25 | WELLCOME SANGER INST | 44946000 | 89071765 |
| HLrhiLepi1 | Rhinolophus lepidus | Blyths horseshoe bat | | 188570 | Mammalia; Theria; Euth | GCA_059469455.1 | NCBI | ASM5946945v1 | Scaffold | 16.07.26 | Ashoka University | 5109789 | 5296598 |
| HLrhiPea1 | Rhinolophus pearsonii | Pearsons horseshoe bat | Rhinolophus pearso | 188571 | Mammalia; Theria; Euth | https://ngdc.cncb.ac.cn/ | https://ngdc.cncb.ac.cn/gwh/Assembly/86072/show; Huabin Zhao | | | 26.04.24 | | 41003416 | 172778956 |
| HLrhiLuc4 | Rhinolophus perniger lanosus | Northern woolly horseshoe bat | Rhinolophus lanosu | 337453 | Mammalia; Theria; Euth | GCA_043748575.1 | NCBI, Bat1K | | | 04.10.21 | | 53323821 | 154900566 |
| HLrhiPus1 | Rhinolophus pusillus | Least horseshoe bat | | 159858 | Mammalia; Theria; Euth | Sciencedb https://doi.org | Sciencedb https://doi.org/10.57760/sciencedb.11285 | | | 26.12.24 | | 41071 | 69535741 |
| HLrhiRex1 | Rhinolophus rex | king horseshoe bat | | 188572 | Mammalia; Theria; Euth | GCA_041825415.1 | NCBI | ASM4182541v1 | Chromosome | 09.09.24 | East China Normal Universit | 75261663 | 94173463 |
| HLrhiSin1 | Rhinolophus sinicus | Chinese rufous horseshoe bat | Rhinolophus rouxii | 89399 | Mammalia; Theria; Euth | GCA_001888835.1 | NCBI | ASM188883v1 | Scaffold | 04.12.16 | SKLEC & IECR | 37803 | 3754400 |
| HLrhiSin4 | Rhinolophus sinicus | Chinese rufous horseshoe bat | Rhinolophus rouxii | 89399 | Mammalia; Theria; Euth | GCA_036562045.1 | NCBI | ASM3656204v1 | Chromosome | 26.06.24 | Kunming Institute of Zoology | 42906106 | 166556632 |
| HLrhiSin3 | Rhinolophus sinicus | Chinese rufous horseshoe bat | Rhinolophus rouxii | 89399 | Mammalia; Theria; Euth | https://ngdc.cncb.ac.cn/ | https://ngdc.cncb.ac.cn/gwh/Assembly/86071/show; Huabin Zhao | | | 08.02.23 | | 45677871 | 182896001 |
| HLrhiSini5 | Rhinolophus sinicus | Chinese rufous horseshoe bat | Rhinolophus rouxii | 89399 | Mammalia; Theria; Euth | GCA_057876585.1 | NCBI | RSI-T2T | Chromosome | 03.06.26 | Kunming Institute of Zoology | 188912077 | 188912077 |
| HLrhiTri2 | Rhinolophus trifoliatus | Trefoil horseshoe bat | | 430492 | Mammalia; Theria; Euth | GCA_043728145.1 | NCBI, Bat1K | | | 03.10.21 | | 11115074 | 184920896 |
| HLrhiSed2 | Rhinolophus yonghoiseni | Yong Hoi Sens woolly horseshoe | Rhinolophus yongh | 59480 | Mammalia; Theria; Euth | GCA_043880425.1 | NCBI, Bat1K | | | 03.10.21 | | 28095277 | 181652838 |
| HLrhiPum1A | Rhinophylla pumilio | dwarf little fruit bat | | 138707 | Mammalia; Theria; Euth | GCA_985607415.1 | Bat1K 21 Families project; Morales et al. Nature 2026 | | | 05.04.24 | | 72040000 | 183839328 |
| HLrhiBiet3 | Rhinopithecus bieti | Black-and-white snub-nosed mon | Pygathrix bieti,Yunn | 61621 | Mammalia; Theria; Euth | https://ngdc.cncb.ac.cn/ | https://ngdc.cncb.ac.cn/gwh/Assembly/24510/show | | | 09.04.25 | | 5779005 | 145697888 |
| rhiBie1 | Rhinopithecus bieti | black snub-nosed monkey | Pygathrix bieti | 61621 | Mammalia; Theria; Euth | GCF_001698545.1 | NCBI | ASM169854v1 | Scaffold | 03.08.16 | Laboratory for conservation | 36417 | 2225337 |
| HLrhiRox2 | Rhinopithecus roxellana | golden snub-nosed monkey | Pygathrix roxellana | 61622 | Mammalia; Theria; Euth | GCA_007565055.1 | NCBI | ASM756505v1 | Chromosome | 29.07.19 | Northwest University | 5723610 | 144559847 |
| HLrhiStr1 | Rhinopithecus strykeri | Burmese snub-nosed monkey | Myanmar snub-nos | 1194336 | Mammalia; Theria; Euth | GCA_023764705.1 | NCBI | ASM2376470v1 | Contig | 17.06.22 | BGI-Shenzhen | 16766498 | 16766498 |
| HLrhiCyst1A | Rhinopoma cystops | Egyptian mouse-tailed bat | Rhinopoma hardwic | 1034335 | Mammalia; Theria; Euth | GCA_055761895.1 | NCBI | mRhiCys1.hap1 | Chromosome | 10.03.26 | Bat1K Project | 31224982 | 160986869 |
| HLrhiCyst1B | Rhinopoma cystops | Egyptian mouse-tailed bat | Rhinopoma hardwic | 1034335 | Mammalia; Theria; Euth | GCA_055761905.1 | NCBI | mRhiCys1.hap2 | Chromosome | 10.03.26 | Bat1K Project | 32762973 | 154095941 |
| HLrhiMic1 | Rhinopoma microphyllum | Greater mouse-tailed bat | | 173903 | Mammalia; Theria; Euth | GCA_043880545.1 | NCBI, Bat1K | | | 19.10.21 | | 33347918 | 146810189 |
| HLrhiMus1 | Rhinopoma muscatellum | Small mouse-tailed bat | | 173902 | Mammalia; Theria; Euth | GCA_985616865.1 | Bat1K 21 Families project; Morales et al. Nature 2026 | | | 16.11.22 | | 29866387 | 167296730 |
| HLrhiPru1 | Rhizomys pruinosus | hoary bamboo rat | | 53275 | Mammalia; Theria; Euth | GCA_009823505.1 | NCBI | RhiPru_1.0 | Scaffold | 31.12.19 | Chinese Academy of Scienc | 103291 | 2203772 |
| HLrhoOpi1 | Rhombomys opimus | great gerbil | | 186474 | Mammalia; Theria; Euth | GCA_010120015.1 | NCBI | ASM1012001v1 | Scaffold | 04.02.20 | University of Oslo | 56880 | 3610217 |
| HLrhyPet1A | Rhynchocyon petersi | Black and rufous elephant shrew | black and rufous se | 320637 | Mammalia; Theria; Euth | GCA_043290085.1 | NCBI | mRhyPet1.hap1 | Chromosome | 17.10.24 | Vertebrate Genomes Project | 13617243 | 521973465 |
| HLrhyPet1B | Rhynchocyon petersi | Black and rufous elephant shrew | black and rufous se | 320637 | Mammalia; Theria; Euth | GCA_043290065.1 | NCBI | mRhyPet1.hap2 | Chromosome | 17.10.24 | Vertebrate Genomes Project | 13791435 | 546604020 |
| HLrhySor1 | Rhynchomys soricoides | Mount Data shrew rat | | 1217597 | Mammalia; Theria; Euth | GCA_019843965.1 | NCBI | ASM1984396v1 | Scaffold | 01.09.21 | University of Pennsylvania | 79773 | 7860034 |
| HLrhyNas2A | Rhynchonycteris naso | Proboscis bat | Vespertilio naso | 249017 | Mammalia; Theria; Euth | GCA_037038545.1 | NCBI | mRhyNas2.hap1 | Chromosome | 06.03.24 | Bat1K Project | 86271459 | 286991050 |
| HLrhyNas2B | Rhynchonycteris naso | Proboscis bat | Vespertilio naso | 249017 | Mammalia; Theria; Euth | GCA_037038555.1 | NCBI | mRhyNas2.hap2 | Chromosome | 06.03.24 | Bat1K Project | 108301702 | 288038771 |
| HLrouAeg4 | Rousettus aegyptiacus | Egyptian rousette | Rousettus egyptiac | 9407 | Mammalia; Theria; Euth | GCA_014176215.1 | NCBI, Bat1K | | | 14.10.19 | | 21756723 | 113811795 |
| HLrouLes1 | Rousettus leschenaultii | Leschenaults rousette | Rousettus leschena | 9408 | Mammalia; Theria; Euth | GCA_015472975.1 | NCBI | rouLes_1.0 | Scaffold | 30.10.20 | Comparative Genomics Labo | 40477 | 32720144 |
| HLrouLesc2A | Rousettus leschenaultii | Leschenaults rousette | Pteropus leschenau | 9408 | Mammalia; Theria; Euth | GCA_053538355.1 | NCBI | ASM5353835v1 | Chromosome | 18.11.25 | SOUTHERN MARINE SCIE | 86068516 | 116991804 |
| HLrouMad1 | Rousettus madagascariensis | Madagascan rousette | | 77223 | Mammalia; Theria; Euth | GCA_028533395.1 | DNA Zoo Consortium | | | 01.08.20 | | 63376 | 85834856 |
| HLrouMada2A | Rousettus madagascariensis | Madagascan rousette | | 77223 | Mammalia; Theria; Euth | GCA_059802055.1 | NCBI | mRouMad1.hap1 | Chromosome | 04.08.26 | Vertebrate Genomes Project | 97805667 | 116578547 |
| HLrucEldSia1 | Rucervus eldii siamensis | Elds deer | Cervus eldii siamen | 141656 | Mammalia; Theria; Euth | GCA_034233915.1 | NCBI | ASM3423391v1 | Scaffold | 08.12.23 | Chulalongkorn University | 24835543 | 24616240 |
| HLrucEldiTha2A | Rucervus eldii thamin | Elds deer | Cervus eldi thamin, | 208364 | Mammalia; Theria; Euth | GCA_054824865.1 | NCBI | mRucEld1.hap1 | Chromosome | 29.01.26 | Vertebrate Genomes Project | 49828967 | 78233389 |
| HLrupRup1 | Rupicapra rupicapra | Chamois | Capra rupicapra | 34869 | Mammalia; Theria; Euth | GCA_963981305.1 | NCBI | mRupRup1.1 | Chromosome | 10.03.24 | Centro Nacional de An√°lisis | 77662214 | 100920001 |
| HLrusAlf1 | Rusa alfredi | Visayan spotted deer | Cervus alfredi | 1088129 | Mammalia; Theria; Euth | GCA_038501445.1 | NCBI | RusAlf_1.1 | Scaffold | 26.04.24 | Philippine Genome Center V | 45918 | 75199327 |
| HLsacBil1 | Saccopteryx bilineata | greater sac-winged bat | | 59482 | Mammalia; Theria; Euth | GCF_036850765.1 | NCBI, Bat1K | | | 04.11.20 | | 20047694 | 300074216 |
| HLsacLep1 | Saccopteryx leptura | lesser sac-winged bat | | 249018 | Mammalia; Theria; Euth | GCF_036850995.1 | NCBI, Bat1K | | | 17.04.21 | | 17619988 | 224759591 |
| HLlagAus1 | Sagmatias australis | Peales dolphin | Lagenorhynchus au | 103586 | Mammalia; Theria; Euth | CNGB Sequence Archiv | CNGB Sequence Archive | | | 01.10.21 | | 41825 | 384955 |
| HLlagObl2 | Sagmatias obliquidens | Pacific white-sided dolphin | Lagenorhynchus ob | 90247 | Mammalia; Theria; Euth | DNA Zoo Consortium | DNA Zoo Consortium | | | 07.02.21 | | 254944 | 107447310 |
| HLsagImp1 | Saguinus imperator | tamarin | emperor tamarin | 9491 | Mammalia; Theria; Euth | GCA_004024885.1 | NCBI | SagImp_v1_BIUU | Scaffold | 15.01.19 | Broad Institute | 53787 | 65636 |
| HLsagLabi1 | Saguinus labiatus | Red-chested mustached tamarin | | 78454 | Mammalia; Theria; Euth | GCA_963575005.1 | NCBI | PGDP_SagLab | Scaffold | 03.11.23 | IBE(CSIC-UNIVERSITAT PO | 30080 | 30082 |
| HLsagMid1 | Saguinus midas | Midas tamarin | | 30586 | Mammalia; Theria; Euth | GCA_021498475.1 | NCBI | ASM2149847v1 | Chromosome | 19.01.22 | BGI-Shenzhen | 10987047 | 143273090 |
| HLsagOed1 | Saguinus oedipus | Cotton-top tamarin | | 9490 | Mammalia; Theria; Euth | GCA_031835075.1 | NCBI | ASM3183507v1 | Chromosome | 25.09.23 | The Ohio State University | 91852676 | 148490209 |
| HLsaiTat1 | Saiga tatarica | saiga antelope | | 34875 | Mammalia; Theria; Euth | GCA_004024985.1 | NCBI | SaiTat_v1_BIUU | Scaffold | 15.01.19 | Broad Institute | 6406 | 6453 |
| HLsaiBoli4 | Saimiri boliviensis | Bolivian squirrel monkey | | 27679 | Mammalia; Theria; Euth | GCA_048565385.1 | NCBI | mSaiBol1.pri | Chromosome | 12.03.25 | Vertebrate Genomes Project | 69222429 | 129414808 |
| HLsaiBolBol2 | Saimiri boliviensis boliviensis | Bolivian squirrel monkey | | 39432 | Mammalia; Theria; Euth | GCF_016699345.1 | NCBI | BCM_Sbol_2.0 | Scaffold | 12.01.21 | Baylor College of Medicine H | 4857773 | 87238321 |
| HLsaiBolBol3 | Saimiri boliviensis boliviensis | Bolivian squirrel monkey | | 39432 | Mammalia; Theria; Euth | GCF_016699345.2 | NCBI | BCM_Sbol_2.1 | Scaffold | 12.01.21 | Baylor College of Medicine H | 4857773 | 87238321 |
| HLsaiSci1 | Saimiri sciureus | Common squirrel monkey | Simia sciurea,Sout | 9521 | Mammalia; Theria; Euth | GCA_963573345.1 | NCBI | PGDP_SaiSci | Scaffold | 01.11.23 | IBE(CSIC-UNIVERSITAT PO | 28615 | 28615 |

### Supplementary Table 7: Mammalian genomes aligned to the human, mouse, rat, naked mole rat, and Masai giraffe T2T assemblies.

Reference species are in bold.

| Assembly name | Species | Common name | Other species names | Species Taxonomy ID | Taxonomic Lineage | NCBI accession | Source of assembly | NCBI assembly name | NCBI assembly status | Submission date | Submitter organization | contig N50 (bp) | scaffold N50 (bp) |
|---|---|---|---|---|---|---|---|---|---|---|---|---|---|
| HLsalCra1 | Salpingotus crassicauda | Thick-tailed pygmy jerboa | | 1385376 | Mammalia; Theria; Euth | GCA_040869305.1 | NCBI | SalCra_1.1 | Contig | 25.07.24 | INSTITUTE OF ZOOLOGY, | 13709620 | 13709620 |
| HLsapApe1 | Sapajus apella | Tufted capuchin | Cebus apella,brown | 9515 | Mammalia; Theria; Euth | GCA_009761245.1 | NCBI | GSC_monkey_1.0 | Scaffold | 17.12.19 | Canada's Genomic Enterpris | 144042 | 23742480 |
| HLsapApe3 | Sapajus apella | tufted capuchin | Simia apella,Cebus | 9515 | Mammalia; Theria; Euth | GCA_023762875.2 | NCBI | ASM2376287v2 | Scaffold | 17.06.22 | BGI-Shenzhen | 12583278 | 12583278 |
| HLsarHarr4 | Sarcophilus harrisii | Tasmanian devil | Ursinus harrisii,Sar | 9305 | Mammalia; Theria; Meta | GCF_902635505.1 | NCBI | mSarHar1.11 | Chromosome | 07.11.19 | SC | 62339597 | 611347268 |
| HLscaAqu1 | Scalopus aquaticus | eastern mole | | 71119 | Mammalia; Theria; Euth | GCA_004024925.1 | NCBI | ScaAqu_v1_BIUU | Scaffold | 15.01.19 | Broad Institute | 72421 | 94879 |
| HLscaMos1 | Scaptochirus moschatus | Short-faced mole | | 446353 | Mammalia; Theria; Euth | GCA_042919465.1 | NCBI | ASM4291946v1 | Chromosome | 15.10.24 | Qufu Normal University | 67659624 | 110510357 |
| HLallEla1 | Scarturus elater | small five-toed jerboa | Allactaga elater | 73861 | Mammalia; Theria; Euth | provided by Dong-Dong | provided by Dong-Dong Wu | | | 30.03.19 | | 20238462 | 20238462 |
| HLneoCar1 | Sciurus carolinensis | gray squirrel | Neosciurus caroline | 30640 | Mammalia; Theria; Euth | GCA_020004445.1 | NCBI | ASM2000444v1 | Scaffold | 15.09.21 | Novartis AG | 33020 | 1023051 |
| HLsciCar1 | Sciurus carolinensis | gray squirrel | eastern gray squirre | 30640 | Mammalia; Theria; Euth | GCA_902686445.1 | NCBI | mSciCar1.1 | Chromosome | 26.11.19 | SC | 13975867 | 148229995 |
| HLsciNig1 | Sciurus niger | fox squirrel | eastern fox squirrel | 34861 | Mammalia; Theria; Euth | GCA_020740815.1 | NCBI | VCOM_Snig_1.0 | Scaffold | 04.11.21 | Edward Via College of Osteo | 182340 | 183784 |
| HLsciVul1 | Sciurus vulgaris | Eurasian red squirrel | red squirrel | 55149 | Mammalia; Theria; Euth | GCA_902686455.1 | NCBI | mSciVul1.1 | Chromosome | 26.11.19 | SC | 16333633 | 153872958 |
| HLscoTegu1 | Scotinomys teguina | Alstons brown mouse | Hesperomys teguin | 56236 | Mammalia; Theria; Euth | GCA_049901635.1 | NCBI | ASM4990163v1 | Contig | 24.04.25 | NYU Langone Medical Cente | 1427988 | 1427988 |
| HLscoOrn1 | Scotomanes ornatus | harlequin bat | Nycticejus ornatus | 258957 | Mammalia; Theria; Euth | Sciencedb https://doi.org | Sciencedb https://doi.org/10.57760/sciencedb.11285 | | | 26.12.24 | | 24631 | 23316691 |
| HLscoKuh1 | Scotophilus kuhlii | Lesser asiatic yellow house bat | | 153297 | Mammalia; Theria; Euth | Sciencedb https://doi.org | Sciencedb https://doi.org/10.57760/sciencedb.11285 | | | 26.12.24 | | 28915 | 2683758 |
| HLscuSome1 | Scutisorex somereni | Hero shrew | | 150088 | Mammalia; Theria; Euth | GCA_054737625.1 | NCBI | ScuSom1 | Scaffold | 26.01.26 | Louisiana State University | 3169756 | 109823726 |
| HLsemEnt1 | Semnopithecus entellus | Hanuman langur | Presbytis entellus | 88029 | Mammalia; Theria; Euth | GCA_004025065.1 | NCBI | SemEnt_v1_BIUU | Scaffold | 15.01.19 | Broad Institute | 25064 | 29955 |
| HLsicTriz1A | Sicista trizona | Hungarian birch mouse | Hungarian southern | 3370786 | Mammalia; Theria; Euth | GCA_982266845.1 | NCBI | mSicTri.1 | Chromosome | 14.03.26 | University of Debrecen | 10039119 | 239863222 |
| HLsigHis2 | Sigmodon hispidus | Hispid cotton rat | Sigmodon hispiedis | 42415 | Mammalia; Theria; Euth | GCA_041721565.1 | NCBI | HispidOSU | Chromosome | 03.09.24 | The Ohio State University | 360703 | 107795196 |
| HLsigHisp3 | Sigmodon hispidus | Hispid cotton rat | Sigmodon hispiedis | 42415 | Mammalia; Theria; Euth | GCA_047301775.1 | NCBI | ASM4730177v1 | Chromosome | 30.01.25 | Institute of Microbiology, Chi | 77390441 | 118707662 |
| HLsmiCra1 | Sminthopsis crassicaudata | fat-tailed dunnart | Phascogale crassic | 9301 | Mammalia; Theria; Meta | DNA Zoo Consortium | DNA Zoo Consortium | | | 12.07.22 | | 8654000 | 578922139 |
| HLsmuGig1 | Smutsia gigantea | Giant pangolin | Manis gigantea | 1559511 | Mammalia; Theria; Euth | GCA_032199065.1 | NCBI | SGIG_CAM011_5_02_2020 | Scaffold | 29.09.23 | Universite Toulouse III - Pau | 229536 | 230024 |
| HLsolPar1 | Solenodon paradoxus | Hispaniolan solenodon | | 79805 | Mammalia; Theria; Euth | GCA_004363575.1 | NCBI | SolPar_v1_BIUU | Scaffold | 22.03.19 | Broad Institute | 236847 | 407682 |
| HLsorAra3 | Sorex araneus | European shrew | Eurasian shrew | 42254 | Mammalia; Theria; Euth | GCF_027595985.1 | NCBI | mSorAra2.pri | Chromosome | 09.01.23 | Vertebrate Genomes Project | 4024507 | 374364821 |
| HLsorCin1 | Sorex cinereus | cinereus shrew | Sorex arcticus cine | 36803 | Mammalia; Theria; Euth | GCA_026122425.1 | NCBI | SC2_V1 | Scaffold | 10.11.22 | Trent University | 52203 | 2625934 |
| HLsorFum1 | Sorex fumeus | smoky shrew | | 62283 | Mammalia; Theria; Euth | GCF_029834395.1 | NCBI | SorFum_2.1 | Contig | 17.04.23 | Trent University | 42400022 | 42400022 |
| HLsorHoyi1 | Sorex hoyi | Pygmy shrew | | 9384 | Mammalia; Theria; Euth | GCA_051176035.1 | NCBI | mSorHoy1_p1.1 | Contig | 02.07.25 | Canada's national platform f | 7586340 | 7586340 |
| HLsorMar1 | Sorex maritimensis | Maritime shrew | Sorex arcticus mari | 395025 | Mammalia; Theria; Euth | GCA_030324115.1 | NCBI | SorMar_1.0 | Scaffold | 22.06.23 | Trent University | 39490 | 105017 |
| HLsorMont1 | Sorex monticolus | Montane shrew | | 62903 | Mammalia; Theria; Euth | GCA_059051765.1 | NCBI | mSorMot1_p1.1 | Scaffold | 07.07.26 | Canada's national platform f | 20409050 | 111567860 |
| HLsorOrn1A | Sorex ornatus | Ornate shrew | | 126318 | Mammalia; Theria; Euth | GCA_041430695.1 | NCBI | mSorOrn1.0.p | Scaffold | 22.08.24 | UCLA | 15899521 | 115205878 |
| HLsorOrn1B | Sorex ornatus | Ornate shrew | | 126318 | Mammalia; Theria; Euth | GCA_041430635.1 | NCBI | mSorOrn1.0.a | Scaffold | 22.08.24 | UCLA | 19322863 | 113643214 |
| HLsotFluv1 | Sotalia fluviatilis | Gray dolphin | Delphinus fluviatilis | 103598 | Mammalia; Theria; Euth | GCA_059578065.1 | NCBI | Unicamp_Sflu_1.0 | Chromosome | 22.07.26 | Universidade Estadual de Ca | 119645 | 106206519 |
| HLsotGuia1 | Sotalia guianensis | Guyana river dolphin | Delphinus guianens | 338729 | Mammalia; Theria; Euth | GCA_059578245.1 | NCBI | Sgui_1.0 | Chromosome | 22.07.26 | Universidade Estadual de Ca | 51706 | 105207191 |
| HLsouChi1 | Sousa chinensis | Indo-pacific humpbacked dolphin | | 103600 | Mammalia; Theria; Euth | GCA_007760645.1 | NCBI | ASM776064v1 | Scaffold | 31.07.19 | BGI-SZ | 113766 | 19436979 |
| HLspeVen1 | Speothos venaticus | Bush dog | Cynogale venatica | 68741 | Mammalia; Theria; Euth | GCA_023170115.1 | NCBI | Speothos_venaticus_v01 | Scaffold | 01.04.22 | Center for Research and Ed | 39174 | 111912 |
| HLspeCit1 | Spermophilus citellus | European suslik | Mus citellus,Europe | 9997 | Mammalia; Theria; Euth | GCA_964194105.1 | NCBI | mSpeCit3.1 | Chromosome | 28.06.24 | WELLCOME SANGER INST | 3445081 | 155990855 |
| HLspeDau1 | Spermophilus dauricus | Daurian ground squirrel | Citellus dauricus | 99837 | Mammalia; Theria; Euth | GCA_002406435.1 | NCBI | ASM240643v1 | Scaffold | 28.09.17 | BGI-shenzhen | 34849 | 1761345 |
| HLspiGra1 | Spilogale gracilis | western spotted skunk | | 30551 | Mammalia; Theria; Euth | GCA_004023965.1 | NCBI | SpiGra_v1_BIUU | Scaffold | 15.01.19 | Broad Institute | 63054 | 85970 |
| HLspiInt1 | Spilogale interrupta | plains spotted skunk | Spilogale putorius i | 2340998 | Mammalia; Theria; Euth | GCA_023159085.1 | NCBI | UWYO_SpInte_0.1 | Contig | 27.04.22 | University of Wyoming | 16718385 | 16718385 |
| HLsteAtt1 | Stenella attenuata | bridled dolphin | pantropical spotted | 9735 | Mammalia; Theria; Euth | DNA Zoo Consortium | DNA Zoo Consortium | | | 21.07.21 | | 48983 | 93377156 |
| HLsteCly1 | Stenella clymene | Clymene dolphin | | 103589 | Mammalia; Theria; Euth | DNA Zoo Consortium | DNA Zoo Consortium | | | 10.04.22 | | 35184 | 75183736 |
| HLsteCoe1 | Stenella coeruleoalba | striped dolphin | Delphinus coeruleo | 9737 | Mammalia; Theria; Euth | GCA_951394435.1 | NCBI | mSteCoe1.1 | Chromosome | 16.06.23 | WELLCOME SANGER INST | 3590204 | 105253534 |
| HLsteFro1 | Stenella frontalis | Atlantic spotted dolphin | | 103590 | Mammalia; Theria; Euth | DNA Zoo Consortium | DNA Zoo Consortium | | | 21.07.21 | | 82553 | 97674026 |
| HLsteLonOri1 | Stenella longirostris orientalis | spinner dolphin | pantropical spinner | 158747 | Mammalia; Theria; Euth | DNA Zoo Consortium | DNA Zoo Consortium | | | 21.07.21 | | 42958 | 90858316 |
| HLsteBre1 | Steno bredanensis | rough-toothed dolphin | | 46167 | Mammalia; Theria; Euth | DNA Zoo Consortium | DNA Zoo Consortium | | | 12.02.21 | | 59460 | 94897118 |
| HLstuHon1 | Sturnira hondurensis | Honduras yellow-shouldered bat | | 192404 | Mammalia; Theria; Euth | GCA_014824575.1 | NCBI | WHU_Shon_v2 | Scaffold | 30.09.20 | College of Life Sciences at W | 2136421 | 10164808 |
| HLstuParv1A | Sturnira parvidens | Northern Yellow-shouldered Bat | Sturnira lilium parvi | 196700 | Mammalia; Theria; Euth | GCA_054855685.1 | NCBI | mStuPar1.hap1 | Chromosome | 30.01.26 | Bat1K Project | 48411880 | 149586925 |
| HLstuParv1B | Sturnira parvidens | Northern Yellow-shouldered Bat | Sturnira lilium parvi | 196700 | Mammalia; Theria; Euth | GCA_054855695.1 | NCBI | mStuPar1.hap2 | Chromosome | 30.01.26 | Bat1K Project | 50527669 | 157872161 |
| HLsunEtr1 | Suncus etruscus | white-toothed pygmy shrew | Sorex etruscus | 109475 | Mammalia; Theria; Euth | GCF_024139225.1 | NCBI | mSunEtr1.pri.cur | Chromosome | 06.07.22 | Vertebrate Genomes Project | 5042816 | 131952995 |
| HLsunEtr2 | Suncus etruscus | White-toothed pygmy shrew | Sorex etruscus | 109475 | Mammalia; Theria; Euth | GCA_061549455.1 | Hiller lab, Senckenberg | | | 09.11.24 | | 4995335 | 127266172 |
| HLsunMuri1 | Suncus murinus | House shrew | Sorex murinus,Asia | 9378 | Mammalia; Theria; Euth | GCA_055769025.1 | NCBI | Smur_1.0 | Chromosome | 10.03.26 | Guangzhou university | 108479493 | 128092613 |
| HLsurSur2 | Suricata suricatta | meerkat | suricate,slender-tai | 37032 | Mammalia; Theria; Euth | GCA_004023905.1 | NCBI | SurSur_v1_BIUU | Scaffold | 15.01.19 | Broad Institute | 148487 | 186735 |
| HLsusCeb1 | Sus cebifrons | Visayan warty pig | | 315377 | Mammalia; Theria; Euth | GCA_905335845.1 | NCBI | Sus_cebifrons.v1 | Scaffold | 22.09.22 | WAGENINGEN UR | 159795 | 141782568 |
| HLsusScro12 | Sus scrofa | Pig | swine,Sus scrofa P | 9823 | Mammalia; Theria; Euth | GCA_048338725.1 | NCBI | T2T_pig1.0 | Complete Genome | 05.03.25 | China Agricultural University | 144930921 | 144930921 |
| susScr11 | Sus scrofa | pig | wild boar,pigs,swine | 9823 | Mammalia; Theria; Euth | GCF_000003025.6 | NCBI | Sscrofa11.1 | Chromosome | 07.02.17 | The Swine Genome Sequen | 48231277 | 88231837 |
| HLsylGri1 | Sylvicapra grimmia | bush duiker | | 119562 | Mammalia; Theria; Euth | GCA_006408735.1 | NCBI | CMD | Scaffold | 24.06.19 | Northwestern Polytechnical | 9720 | 583330 |
| HLsylBac1 | Sylvilagus bachmani | brush rabbit | | 365149 | Mammalia; Theria; Euth | DNA Zoo Consortium | DNA Zoo Consortium | | | 18.10.20 | | 57936 | 110456461 |
| HLsylFlo1 | Sylvilagus floridanus | eastern cottontail | Lepus sylvaticus flo | 9988 | Mammalia; Theria; Euth | GCA_949820135.1 | NCBI | mSylFlo1.10 | Chromosome | 19.04.23 | Wellcome Sanger Institute | 34907720 | 129271642 |
| HLsymSyn3 | Symphalangus syndactylus | siamang | Simia syndactyla,H | 9590 | Mammalia; Theria; Euth | GCF_028878055.1 | NCBI | NHGRI_mSymSyn1-v1.1-hic | Chromosome | 28.02.23 | National Human Genome Re | 141752677 | 142586120 |
| HLsymSyn4 | Symphalangus syndactylus | siamang | Hylobates syndacty | 9590 | Mammalia; Theria; Euth | GCA_028878055.3 | NCBI | | | 12.01.24 | | 146713733 | 146713733 |

### Supplementary Table 7: Mammalian genomes aligned to the human, mouse, rat, naked mole rat, and Masai giraffe T2T assemblies.

Reference species are in bold.

| Assembly name | Species | Common name | Other species names | Species Taxonomy ID | Taxonomic Lineage | NCBI accession | Source of assembly | NCBI assembly name | NCBI assembly status | Submission date | Submitter organization | contig N50 (bp) | scaffold N50 (bp) |
|---|---|---|---|---|---|---|---|---|---|---|---|---|---|
| HLsynCaf1 | Syncerus caffer | African buffalo | | 9970 | Mammalia; Theria; Euth | GCA_902500845.1 | NCBI | africanbuffalo | Scaffold | 26.11.19 | ABER | 2018310 | 69160875 |
| HLtacAcu2 | Tachyglossus aculeatus | Australian echidna | Myrmecophaga acu | 9261 | Mammalia; Prototheria; | GCF_015852505.1 | NCBI | mTacAcu1.pri | Chromosome | 09.12.20 | Vertebrate Genomes Project | 19859057 | 63379719 |
| HLtadBra3 | Tadarida brasiliensis | Brazilian free-tailed bat | | 9438 | Mammalia; Theria; Euth | GCA_030848825.1 | NCBI | DD_mTadBra1_pri | Complete Genome | 22.08.23 | Bat1K | 86333355 | 111098925 |
| HLtadTeni1A | Tadarida teniotis | European free-tailed bat | Cephalotes teniotis | 59483 | Mammalia; Theria; Euth | GCA_976988885.1 | NCBI | mTadTen1.hap1.1 | Chromosome | 08.11.25 | WELLCOME SANGER INST | 53136000 | 115364848 |
| HLtalEur1A | Talpa europaea | European mole | Talpa sp. PPW-200 | 9375 | Mammalia; Theria; Euth | GCA_964194135.1 | NCBI | mTalEur1.hap1.1 | Chromosome | 28.06.24 | WELLCOME SANGER INST | 3421604 | 136888642 |
| HLtalEur1B | Talpa europaea | European mole | Talpa sp. PPW-200 | 9375 | Mammalia; Theria; Euth | GCA_964194205.1 | NCBI | mTalEur1.hap2.1 | Scaffold | 27.06.24 | WELLCOME SANGER INST | 3507589 | 136515677 |
| HLtalOcc1 | Talpa occidentalis | Iberian mole | | 50954 | Mammalia; Theria; Euth | GCA_014898055.1 | NCBI | MPIMG_talOcc4 | Scaffold | 19.10.20 | Max Planck Institute for Mole | 2611709 | 119847213 |
| HLtamTet2 | Tamandua tetradactyla | southern tamandua | | 48850 | Mammalia; Theria; Euth | GCA_023851605.1 | NCBI | mTamTet1.pri | Chromosome | 22.06.22 | Vertebrate Genomes Project | 9869167 | 174634624 |
| HLtamSib1 | Tamias sibiricus | Siberian chipmunk | Tamias asiaticus,Eu | 64680 | Mammalia; Theria; Euth | GCA_025594165.1 | NCBI | ASM2559416v1 | Chromosome | 06.10.22 | Qufu Normal University | 9422552 | 172614981 |
| HLtamSibi2 | Tamias sibiricus | Siberian chipmunk | Sciurus sibiricus,Eu | 64680 | Mammalia; Theria; Euth | GCA_047496905.1 | NCBI | ASM4749690v1 | Chromosome | 07.02.25 | China Astronaut Research a | 9155588 | 166459957 |
| HLtamHuds1 | Tamiasciurus hudsonicus | American red squirrel | red squirrel | 10009 | Mammalia; Theria; Euth | GCA_057657825.1 | NCBI, VGP https://genomeark.s3.amazonaws.com/index.html?pre | | | 01.05.26 | | 94737435 | 213340194 |
| HLtapMel2 | Taphozous melanopogon | black-bearded tomb bat | | 187003 | Mammalia; Theria; Euth | Sciencedb https://doi.org | Sciencedb https://doi.org/10.57760/sciencedb.11285 | | | 25.12.24 | | 166283 | 123333799 |
| HLtapMel1 | Taphozous melanopogon | black-bearded tomb bat | | 187003 | Mammalia; Theria; Euth | GCA_044509165.1 | Huabin Zhao | | | 22.05.24 | | 47053424 | 126147252 |
| HLtapInd1 | Tapirus indicus | Asiatic tapir | Malayan tapir | 9802 | Mammalia; Theria; Euth | GCA_004024905.1 | NCBI | TapInd_v1_BIUU | Scaffold | 15.01.19 | Broad Institute | 225792 | 308930 |
| HLtapInd2 | Tapirus indicus | Asiatic tapir | Malayan tapir | 9802 | Mammalia; Theria; Euth | DNA Zoo Consortium | DNA Zoo Consortium | | | 02.09.20 | | 155433 | 111226585 |
| HLtapIndi3A | Tapirus indicus | Asiatic tapir | Malayan tapir | 9802 | Mammalia; Theria; Euth | GCA_031878655.1 | NCBI | mTapInd1.hap1 | Chromosome | 25.09.23 | Vertebrate Genomes Project | 52012120 | 129321892 |
| HLtapIndi3B | Tapirus indicus | Asiatic tapir | Malayan tapir | 9802 | Mammalia; Theria; Euth | GCA_031878705.1 | NCBI | mTapInd1.hap2 | Chromosome | 25.09.23 | Vertebrate Genomes Project | 56553937 | 129754520 |
| HLtapTer1 | Tapirus terrestris | Brazilian tapir | South American tap | 9801 | Mammalia; Theria; Euth | GCA_004025025.1 | NCBI | TapTer_v1_BIUU | Scaffold | 15.01.19 | Broad Institute | 164193 | 186384 |
| HLtapTer2 | Tapirus terrestris | Brazilian tapir | South American tap | 9801 | Mammalia; Theria; Euth | DNA Zoo Consortium | DNA Zoo Consortium | | | 13.04.21 | | 45588 | 47139982 |
| HLtaxTax1 | Taxidea taxus jeffersonii | American badger | | 2282171 | Mammalia; Theria; Euth | GCA_003697995.1 | NCBI | ASM369799v1 | Scaffold | 30.10.18 | Canada's Genomic Enterpris | 37750 | 54556 |
| HLtenEca1A | Tenrec ecaudatus | Tailless tenrec | tail-less tenrec | 94439 | Mammalia; Theria; Euth | TBG Hillerlab, Fauna | TBG Hillerlab, Fauna | | | 02.09.23 | | 54617000 | 133279229 |
| HLtenEca1B | Tenrec ecaudatus | Tailless tenrec | tail-less tenrec | 94439 | Mammalia; Theria; Euth | TBG Hillerlab, Fauna | TBG Hillerlab, Fauna | | | 02.09.23 | | 71825797 | 156487869 |
| HLtenEcau2A | Tenrec ecaudatus | Tailless tenrec | Erinaceus ecaudatu | 94439 | Mammalia; Theria; Euth | GCF_050624435.1 | NCBI | mTenEca1.hap1 | Chromosome | 30.05.25 | Vertebrate Genomes Project | 41601014 | 163958880 |
| HLtenEcau2B | Tenrec ecaudatus | Tailless tenrec | Erinaceus ecaudatu | 94439 | Mammalia; Theria; Euth | GCA_050624465.1 | NCBI | mTenEca1.hap2 | Chromosome | 30.05.25 | Vertebrate Genomes Project | 54742630 | 165248668 |
| HLtheGel1 | Theropithecus gelada | gelada | bleeding heart babo | 9565 | Mammalia; Theria; Euth | GCA_003255815.1 | NCBI | Tgel_1.0 | Chromosome | 19.06.18 | Kenneth Chiou's shared sub | 310061 | 130230028 |
| HLthoBot2A | Thomomys bottae | Bottas pocket gopher | | 10013 | Mammalia; Theria; Euth | GCA_031878675.1 | NCBI | mThoBot2.hap1 | Chromosome | 25.09.23 | Vertebrate Genomes Project | 5921125 | 64418693 |
| HLthoBot2B | Thomomys bottae | Bottas pocket gopher | | 10013 | Mammalia; Theria; Euth | GCA_031878665.1 | NCBI | mThoBot2.hap2 | Chromosome | 25.09.23 | Vertebrate Genomes Project | 6183328 | 61325068 |
| HLthrSwi1 | Thryonomys swinderianus | Greater cane rat | | 10169 | Mammalia; Theria; Euth | GCA_004025085.1 | NCBI | ThrSwi_v1_BIUU | Scaffold | 15.01.19 | Broad Institute | 18955 | 21523 |
| HLthyCyno2 | Thylacinus cynocephalus | Tasmanian wolf | thylacine,Tasmania | 9275 | Mammalia; Theria; Meta | GCA_007646695.3 | NCBI | UniMelb_ThyCyn2.0_hybrid_ | Chromosome | 04.04.22 | The University of Melbourne | 15023 | 629085701 |
| HLthyTri1 | Thyroptera tricolor | Spixs disk-winged bat | | 124759 | Mammalia; Theria; Euth | GCA_985616965.1 | Bat1K 21 Families project; Morales et al. Nature 2026 | | | 16.04.21 | | 81080865 | 174789141 |
| HLtokMue1 | Tokudaia muenninki | Okinawa island spiny rat | Tokudamys osimen | 742503 | Mammalia; Theria; Euth | GCA_036184385.1 | NCBI | Tmue1 | Scaffold | 08.09.23 | Hokkaido University, Gradua | 19740843 | 121843864 |
| HLtokOsi1 | Tokudaia osimensis | Amami-oshima island spiny rat | Rattus jerdoni osim | 73109 | Mammalia; Theria; Euth | GCA_027943515.1 | NCBI | T_osimensis_1.0 | Scaffold | 01.11.22 | Hokkaido University, Gradua | 52400 | 10966626 |
| HLtokTok1 | Tokudaia tokunoshimensis | Tokunoshima spiny rat | | 742508 | Mammalia; Theria; Euth | GCA_036184795.1 | NCBI | Ttok1 | Scaffold | 08.09.23 | Hokkaido University, Gradua | 13597559 | 125076325 |
| HLtolMat1 | Tolypeutes matacus | southern three-banded armadillo | | 183749 | Mammalia; Theria; Euth | GCA_004025125.1 | NCBI | TolMat_v1_BIUU | Scaffold | 15.01.19 | Broad Institute | 9441 | 10217 |
| HLtolMata2 | Tolypeutes matacus | southern three-banded armadillo | | 183749 | Mammalia; Theria; Euth | GCA_026826555.1 | NCBI | mTolMat1 | Scaffold | 12.12.22 | University of California, Davi | 129379 | 12561802 |
| HLtonSau1 | Tonatia bakeri | stripe-headed round-eared bat | previously called To | 171122 | Mammalia; Theria; Euth | GCA_004024845.1 | NCBI | TonSau_v1_BIUU | Scaffold | 15.01.19 | Broad Institute | 141649 | 165561 |
| HLtraCir2 | Trachops cirrhosus | fringe-lipped bat | | 148073 | Mammalia; Theria; Euth | GCA_028533065.1 | DNA Zoo Consortium | | | 06.07.22 | | 59419 | 124458213 |
| HLtraCir4A | Trachops cirrhosus | Fringe-lipped bat | Vampyrus cirrhosus | 148073 | Mammalia; Theria; Euth | GCA_985607395.1 | TBG | | | 05.07.24 | | 61772694 | 170141541 |
| HLtraFra1 | Trachypithecus francoisi | Francoiss langur | Francois's leaf mon | 54180 | Mammalia; Theria; Euth | GCA_009764315.1 | NCBI | Tfra_2.0 | Scaffold | 18.12.19 | INSTITUTE OF ZOOLOGY, | 16182741 | 130977661 |
| HLtraGer1 | Trachypithecus germaini | Indochinese lutung | Trachypithecus ma | 271260 | Mammalia; Theria; Euth | GCA_047047975.1 | NCBI | ASM4704797v1 | Contig | 23.01.25 | Northwest University | 55907425 | 55907425 |
| HLtraPhaCre1 | Trachypithecus phayrei crepus | Phayres leaf monkey | Trachypithecus cre | 272121 | Mammalia; Theria; Euth | GCA_023762245.1 | NCBI | ASM2376224v1 | Contig | 17.06.22 | BGI-Shenzhen | 14781066 | 14781066 |
| HLtraShor1 | Trachypithecus shortridgei | Shortridges langur | | 1042121 | Mammalia; Theria; Euth | GCA_054345695.1 | NCBI | ASM5434569v1 | Scaffold | 05.01.26 | Northwest University | 50335884 | 134094747 |
| HLtraEurIsa1 | Tragelaphus eurycerus isaaci | mountain bongo | eastern bongo,bong | 2878564 | Mammalia; Theria; Euth | DNA Zoo Consortium | DNA Zoo Consortium | | | 13.07.22 | | 90994 | 192009155 |
| HLtraImb1 | Tragelaphus imberbis | lesser kudu | | 9947 | Mammalia; Theria; Euth | GCA_006410775.1 | NCBI | LEK | Scaffold | 24.06.19 | Northwestern Polytechnical | 12858 | 1775046 |
| HLtraScr1 | Tragelaphus scriptus | bushbuck | | 66440 | Mammalia; Theria; Euth | GCA_006410495.1 | NCBI | BUB | Scaffold | 24.06.19 | Northwestern Polytechnical | 28350 | 890554 |
| HLtraStr1 | Tragelaphus strepsiceros | greater kudu | | 9946 | Mammalia; Theria; Euth | GCA_006410795.1 | NCBI | GTK | Scaffold | 24.06.19 | Northwestern Polytechnical | 33649 | 511483 |
| HLtraJav1 | Tragulus javanicus | Java mouse-deer | Lesser Malay chevr | 9849 | Mammalia; Theria; Euth | GCA_004024965.2 | NCBI | ASM402496v2 | Scaffold | 15.07.19 | Broad Institute | 80230 | 14082842 |
| HLtraKan2 | Tragulus kanchil | Lesser mouse deer | | 1088131 | Mammalia; Theria; Euth | GCA_022376925.1 | NCBI | ASM2237692v1 | Scaffold | 23.02.22 | Northwestern Polytechnical | 29645945 | 224309082 |
| HLtreOrn2 | Tremarctos ornatus | spectacled bear | | 9638 | Mammalia; Theria; Euth | DNA Zoo Consortium | DNA Zoo Consortium | | | 20.09.21 | | 116620 | 104741234 |
| HLtreOrna3 | Tremarctos ornatus | Spectacled bear | Ursus ornatus | 9638 | Mammalia; Theria; Euth | GCA_054642835.1 | NCBI | mTreOrn2.0.pri | Chromosome | 21.01.26 | University of California, Sant | 61126696 | 106594636 |
| HLtriPer1A | Triaenops persicus | Persian trident bat | | 329870 | Mammalia; Theria; Euth | GCA_985607305.1 | Bat1K 21 Families project; Morales et al. Nature 2026 | | | 01.09.22 | | 48582998 | 161736923 |
| HLtriPer1B | Triaenops persicus | Persian trident bat | | 329870 | Mammalia; Theria; Euth | GCA_988285815.1 | Bat1K 21 Families project; Morales et al. Nature 2026 | | | 01.09.22 | | 62685066 | 161399789 |
| HLtriInu1A | Trichechus inunguis | Amazon manatee | Manatus inunguis,A | 9777 | Mammalia; Theria; Euth | GCA_046562895.1 | NCBI | mTriInu1 haplotype 2 | Chromosome | 08.01.25 | Genomics of Brazilian Biodiv | 25109643 | 123530250 |
| HLtriInu1B | Trichechus inunguis | Amazon manatee | Manatus inunguis,E | 9777 | Mammalia; Theria; Euth | GCA_046562985.1 | NCBI | mTriInu1 haplotype 1 | Chromosome | 08.01.25 | Genomics of Brazilian Biodiv | 16297374 | 121225153 |
| HLtriManLat2 | Trichechus manatus | West Indian manatee | | 9778 | Mammalia; Theria; Euth | DNA Zoo Consortium | DNA Zoo Consortium | | | 07.02.21 | | 33836 | 143724118 |
| HLtriVul1 | Trichosurus vulpecula | common brushtail | common brush-taile | 9337 | Mammalia; Theria; Meta | GCA_011100635.1 | NCBI | mTriVul1.pri | Chromosome | 10.03.20 | Vertebrate Genomes Project | 4314688 | 442560073 |
| HLtriNic1A | Trinycteris nicefori | Niceforos big-eared bat | Micronycteris nicefo | 148068 | Mammalia; Theria; Euth | GCA_985607355.1 | Bat1K 21 Families project; Morales et al. Nature 2026 | | | 31.10.23 | | 102273008 | 160399904 |
| HLtriNic1B | Trinycteris nicefori | Niceforos big-eared bat | Micronycteris nicefo | 148068 | Mammalia; Theria; Euth | GCA_988285605.1 | Bat1K 21 Families project; Morales et al. Nature 2026 | | | 01.11.23 | | 93696125 | 170713866 |
| HLtupChi2 | Tupaia chinensis | Chinese tree shrew | Tupaia belangeri ch | 246437 | Mammalia; Theria; Euth | GCA_033439345.1 | NCBI | KIZ version 2 | Chromosome | 09.11.23 | Kunming Institution of Zoolog | 3217288 | 104643080 |

### Supplementary Table 7: Mammalian genomes aligned to the human, mouse, rat, naked mole rat, and Masai giraffe T2T assemblies.

Reference species are in bold.

| Assembly name | Species | Common name | Other species names | Species Taxonomy ID | Taxonomic Lineage | NCBI accession | Source of assembly | NCBI assembly name | NCBI assembly status | Submission date | Submitter organization | contig N50 (bp) | scaffold N50 (bp) |
|---|---|---|---|---|---|---|---|---|---|---|---|---|---|
| HLtupTan1 | Tupaia tana | large tree shrew | | 70687 | Mammalia; Theria; Euth | GCA_026018925.1 | NCBI, JoanaDamas | | | 15.06.21 | | 7425133 | 112954644 |
| HLturAdu2 | Tursiops aduncus | Indo-pacific bottlenose dolphin | | 79784 | Mammalia; Theria; Euth | DNA Zoo Consortium | DNA Zoo Consortium | | | 02.08.20 | | 197376 | 111961311 |
| HLturTru5 | Tursiops truncatus | common bottlenose dolphin | bottle-nosed dolphi | 9739 | Mammalia; Theria; Euth | GCF_011762595.1 | NCBI | mTurTru1.mat.Y | Chromosome | 27.03.20 | Vertebrate Genomes Project | 9729386 | 108430135 |
| HLtylFul1 | Tylonycteris fulvida | Amber Bamboo Bat | Scotophilus fulvidus | 1964258 | Mammalia; Theria; Euth | Sciencedb https://doi.org | Sciencedb https://doi.org/10.57760/sciencedb.11285 | | | 26.12.24 | | 32060 | 3705047 |
| HLtylPach1 | Tylonycteris pachypus | Lesser bamboo bat | Vespertilio pachypu | 258959 | Mammalia; Theria; Euth | GCA_058224425.1 | NCBI | KIZ_Tpa_1.1 | Contig | 16.06.26 | Kunming Institute of Zoology | 25631324 | 25631324 |
| HLtylRobu1 | Tylonycteris robustula | Greater bamboo bat | | 526822 | Mammalia; Theria; Euth | GCA_055860955.1 | NCBI | ASM5586095v1 | Chromosome | 13.03.26 | Chinese Academy of Scienc | 43459562 | 181107895 |
| HLtypCin1 | Typhlomys cinereus | Soft-furred tree mouse | | 687455 | Mammalia; Theria; Euth | GCA_023101885.1 | NCBI | KIZ_TCIN_v1.0 | Scaffold | 25.04.22 | Kunming Institute of Zoology | 1971523 | 4558085 |
| HLuroPar1 | Urocitellus parryii | Arctic ground squirrel | Spermophilus parry | 9999 | Mammalia; Theria; Euth | GCA_003426925.1 | NCBI | ASM342692v1 | Scaffold | 24.08.18 | UAF | 91013 | 3964291 |
| HLuroPar2A | Urocitellus parryii | Arctic ground squirrel | Spermophilus parry | 9999 | Mammalia; Theria; Euth | GCA_045843805.1 | NCBI | mUroPar1.hap1 | Chromosome | 13.12.24 | Vertebrate Genomes Project | 23164455 | 184159334 |
| HLuroPar2B | Urocitellus parryii | Arctic ground squirrel | Arctomys parryii,Sp | 9999 | Mammalia; Theria; Euth | GCA_045843765.1 | NCBI | mUroPar1.hap2 | Chromosome | 12.12.24 | Vertebrate Genomes Project | 19265769 | 168114946 |
| HLuroCin1 | Urocyon cinereoargenteus | Gray fox | Canis cinereoargen | 55040 | Mammalia; Theria; Euth | GCA_032313775.1 | NCBI | UCinereo1.0 | Chromosome | 04.10.23 | Washington State University | 59386518 | 72908786 |
| HLuroLitCat1 | Urocyon littoralis catalinae | Santa Catalina Island fox | Vulpes littoralis | 1621117 | Mammalia; Theria; Euth | DNA Zoo Consortium | DNA Zoo Consortium | | | 11.10.24 | | 124737 | 65046675 |
| HLuroBil1 | Uroderma convexum | Pacific Tent-making Bat | | 2683985 | Mammalia; Theria; Euth | GCA_985613525.1 | Bat1K 21 Families project; Morales et al. Nature 2026 | | | 30.11.21 | | 35087339 | 134648713 |
| HLuroCau1 | Uromys caudimaculatus | giant uromys | giant white-tailed ra | 36800 | Mammalia; Theria; Euth | DNA Zoo Consortium | DNA Zoo Consortium | | | 11.04.21 | | 49189 | 99048585 |
| HLuroGra1 | Uropsilus gracilis | gracile shrew mole | | 182669 | Mammalia; Theria; Euth | GCA_004024945.1 | NCBI | UroGra_v1_BIUU | Scaffold | 15.01.19 | Broad Institute | 43618 | 55035 |
| HLursAme3 | Ursus americanus | American black bear | Euarctos americanu | 9643 | Mammalia; Theria; Euth | GCF_020975775.1 | NCBI | gsc_jax_bbear_1.0 | Contig | 24.11.21 | Jackson Laboratory | 13882922 | 13882922 |
| HLursAmer4 | Ursus americanus | American black bear | Euarctos americanu | 9643 | Mammalia; Theria; Euth | GCA_024610735.2 | NCBI | mUrsAme1.1.p | Chromosome | 14.07.25 | UCLA | 58859121 | 73012699 |
| HLursArc2 | Ursus arctos | brown bear | grizzly bear | 9644 | Mammalia; Theria; Euth | GCF_023065955.1 | NCBI | UrsArc1.0 | Scaffold | 20.04.22 | Washington State University | 43943000 | 70076652 |
| HLursMar2 | Ursus maritimus | polar bear | white bear,Thalarct | 29073 | Mammalia; Theria; Euth | GCF_017311325.1 | NCBI | ASM1731132v1 | Scaffold | 09.03.21 | University of California, Sant | 206653 | 72237886 |
| HLursThi1 | Ursus thibetanus thibetanus | Asiatic black bear | Selenarctos thibeta | 441215 | Mammalia; Theria; Euth | GCA_009660055.1 | NCBI | ASM966005v1 | Scaffold | 13.11.19 | Northwestern Polytechnical | 145966 | 26803000 |
| HLurvAur1 | Urva auropunctata | small Indian mongoose | Herpestes auropun | 48418 | Mammalia; Theria; Euth | DNA Zoo Consortium | DNA Zoo Consortium | | | 07.10.24 | | 79093 | 132835555 |
| HLvamThy1A | Vampyressa thyone | northern little yellow-eared bat | | 362826 | Mammalia; Theria; Euth | GCA_985607325.1 | Bat1K 21 Families project; Morales et al. Nature 2026 | | | 11.04.24 | | 50268000 | 171624621 |
| HLvamSpec1 | Vampyrum spectrum | Bats | Vespertilio spectrum | 148074 | Mammalia; Theria; Euth | GCA_051314355.1 | NCBI | WHU_Vspe_v1 | Scaffold | 14.07.25 | Wuhan University | 156999 | 1106428 |
| HLvarVar1 | Varecia variegata | ruffed lemur | variegated lemur,Le | 9455 | Mammalia; Theria; Euth | GCA_028533085.1 | NCBI | Varecia_variegata_HiC | Chromosome | 10.02.23 | DNA Zoo | 40155 | 128811464 |
| HLvesMur1 | Vespertilio murinus | particolored bat | | 59485 | Mammalia; Theria; Euth | GCA_963924515.1 | NCBI | mVesMur1.1 | Chromosome | 29.01.24 | WELLCOME SANGER INST | 3319810 | 186292382 |
| HLvesMuri2A | Vespertilio murinus | Particolored bat | | 59485 | Mammalia; Theria; Euth | GCA_963924515.2 | NCBI | mVesMur1.hap1.2 | Chromosome | 09.04.25 | WELLCOME SANGER INST | 48719070 | 187164881 |
| HLvesMuri2B | Vespertilio murinus | Particolored bat | | 59485 | Mammalia; Theria; Euth | GCA_963924695.2 | NCBI | mVesMur1.hap2.2 | Scaffold | 09.04.25 | WELLCOME SANGER INST | 42377883 | 186628349 |
| HLvesSine1 | Vespertilio sinensis | Asian particolored bat | Vespertilio superan | 105273 | Mammalia; Theria; Euth | GCA_061612805.1 | NCBI | ASM61612805v1 | Chromosome | 23.09.26 | City University of Hong Kong | 3829346 | 174533825 |
| HLvicPac4 | Vicugna pacos | alpaca | Lama guanicoe pac | 30538 | Mammalia; Theria; Euth | DNA Zoo Consortium | DNA Zoo Consortium | | | 12.02.21 | | 23086 | 73726673 |
| HLvicPaco5 | Vicugna pacos | Alpaca | Camelus pacos,Lam | 30538 | Mammalia; Theria; Euth | GCF_048564905.1 | NCBI | VicPac4 | Chromosome | 12.03.25 | Texas A&M University | 40278543 | 75404351 |
| HLvicPacHua3 | Vicugna pacos huacaya | alpaca | Lama pacos,Lama | 273913 | Mammalia; Theria; Euth | GCA_000767525.1 | NCBI | Vi_pacos_V1.0 | Scaffold | 11.02.15 | BGI-Shenzhen | 213649 | 5303709 |
| HLvicVicMen1 | Vicugna vicugna mensalis | vicugna | Vicugna mensalis,C | 273917 | Mammalia; Theria; Euth | GCA_013265495.1 | NCBI | ASM1326549v1 | Scaffold | 02.06.20 | Shanxi Agricultural Universit | 340839 | 6158010 |
| HLvomUrs1 | Vombatus ursinus | common wombat | coarse-haired wom | 29139 | Mammalia; Theria; Meta | GCA_900497805.2 | NCBI | bare-nosed wombat genome | Scaffold | 10.12.18 | MRC Institute of Genetics an | 113054 | 28503419 |
| HLvulCor1 | Vulpes corsac | Corsac fox | Canis corsac | 9629 | Mammalia; Theria; Euth | GCA_030463245.1 | NCBI | zhanglab2022 | Chromosome | 18.07.23 | Qufu normal university | 41624634 | 132204642 |
| HLvulFer1 | Vulpes ferrilata | Tibetan sand fox | | 561074 | Mammalia; Theria; Euth | GCA_024500485.1 | NCBI | ASM2450048v1 | Chromosome | 01.08.22 | Qufu Normal University | 52909674 | 133960477 |
| HLvulLag2 | Vulpes lagopus | Arctic fox | Alopex lagopus | 494514 | Mammalia; Theria; Euth | GCF_018345385.1 | NCBI | ASM1834538v1 | Chromosome | 12.05.21 | Hebei Normal University of S | 33460300 | 131537142 |
| HLvulVul2 | Vulpes vulpes | red fox | silver fox,Canis vulp | 9627 | Mammalia; Theria; Euth | DNA Zoo Consortium | DNA Zoo Consortium | | | 12.02.21 | | 53406 | 139030359 |
| HLvulVul3 | Vulpes vulpes | Red fox | silver fox,Canis vulp | 9627 | Mammalia; Theria; Euth | GCA_048418805.1 | NCBI | VulVul3 | Chromosome | 05.03.25 | Texas A&M University | 55675583 | 139969695 |
| HLvulZer1 | Vulpes zerda | fennec fox | fennec,Fennecus z | 68732 | Mammalia; Theria; Euth | provided by Dong-Dong | provided by Dong-Dong Wu | | | 30.03.19 | | 99962 | 15853869 |
| HLxanPyg1 | Xanthonycticebus pygmaeus | pygmy slow loris | Nycticebus interme | 101278 | Mammalia; Theria; Euth | ngdc.cncb.ac.cn/bioproj | https://ngdc.cncb.ac.cn/bioproject/browse/PRJCA003786 | | | 06.06.23 | | 4739222 | 4739222 |
| HLxerIna1 | Xerus inauris | South African ground squirrel | | 234690 | Mammalia; Theria; Euth | GCA_004024805.1 | NCBI | XerIna_v1_BIUU | Scaffold | 15.01.19 | Broad Institute | 64054 | 83865 |
| HLxerRut1 | Xerus rutilus | unstriped ground squirrel | | 226860 | Mammalia; Theria; Euth | GCA_028644305.1 | NCBI, DNA Zoo Consortium | | | 21.07.21 | | 57622 | 127260801 |
| HLzalCal1 | Zalophus californianus | California sea lion | California sealion | 9704 | Mammalia; Theria; Euth | GCA_009762305.1 | NCBI | mZalCal1.pri | Chromosome | 18.12.19 | Vertebrate Genomes Project | 60554208 | 146931682 |
| HLzalCali2 | Zalophus californianus | California sea lion | California sealion,C | 9704 | Mammalia; Theria; Euth | GCF_009762305.2 | NCBI | mZalCal1.pri.v2 | Chromosome | 14.07.20 | Vertebrate Genomes Project | 32626160 | 147124152 |
| HLzapHud1 | Zapus hudsonius | meadow jumping mouse | | 160400 | Mammalia; Theria; Euth | GCA_004024765.1 | NCBI | ZapHud_v1_BIUU | Scaffold | 15.01.19 | Broad Institute | 23350 | 26350 |
| HLzapHudsPre2A | Zapus hudsonius preblei | Prebles meadow jumping mouse | Preble's meadow ju | 289486 | Mammalia; Theria; Euth | GCA_057945845.1 | NCBI | mZapHud1.hap1 | Chromosome | 04.06.26 | Vertebrate Genomes Project | 31064746 | 86172243 |
| HLzipCav1 | Ziphius cavirostris | Cuviers beaked whale | goose-beaked wha | 9760 | Mammalia; Theria; Euth | GCA_004364475.1 | NCBI | ZipCav_v1_BIUU | Scaffold | 22.03.19 | Broad Institute | 3606 | 3608 |

### Supplementary Table 8: Bird genomes aligned to the zebra finch T2T assembly.

The reference species is in bold.

| Assembly name | Species | Common name | Other species names | Species Taxonomy ID | Taxonomic Lineage | NCBI accession | Source of assembly | NCBI assembly name | NCBI assembly status | Submission date | Submitter organization | contig N50 (bp) | scaffold N50 (bp) |
|---|---|---|---|---|---|---|---|---|---|---|---|---|---|
| HLacaCaba1A | Acanthis cabaret | Lesser redpoll | Carduelis flammea | 1603565 | Aves; Neognathae; Neo | GCA_988280675.1 | NCBI | bAcaCab1.hap1.1 | Chromosome | 17.09.26 | WELLCOME SANGER INST | 24643000 | 75809396 |
| HLacaFlam1A | Acanthis flammea | Common redpoll | Fringilla flammea,re | 54769 | Aves; Neognathae; Neo | GCA_987194025.1 | NCBI | bAcaFla1.hap1.1 | Chromosome | 02.09.26 | WELLCOME SANGER INST | 32844042 | 76186267 |
| HLacaChl2 | Acanthisitta chloris | rifleman | Sitta chloris | 57068 | Aves; Neognathae; Neo | GCA_016904835.1 | NCBI | bAcaChl1.pri | Chromosome | 17.02.21 | Vertebrate Genomes Project | 16681756 | 40827287 |
| HLacaPus1 | Acanthiza pusilla | brown thornbill | | 117193 | Aves; Neognathae; Neo | GCA_041053275.1 | https://www.biorxiv.org/content/10.1101/2024.08.30.610474v1 | | | 20.07.19 | | 105781 | 2883131 |
| HLacaMagn1 | Acanthornis magna | Scrubtit | Acanthiza magna | 720576 | Aves; Neognathae; Neo | GCA_036785705.1 | NCBI | bAcamag1.pri.20230524.fas | Contig | 22.02.24 | The University of Sydney | 7715064 | 7715064 |
| HLaccCoo1 | Accipiter cooperii | Coopers hawk | Falco cooperii,Acci | 261198 | Aves; Neognathae; Neo | GCA_024222105.1 | NCBI | ASM2422210v1 | Scaffold | 12.07.22 | Iridian Genomes | 5194 | 35883487 |
| HLaccGen2 | Accipiter gentilis | Northern goshawk | Falco gentilis,Euras | 8957 | Aves; Neognathae; Neo | GCA_929443795.1 | NCBI | bAccGen1.1 | Chromosome | 09.02.22 | WELLCOME SANGER INST | 17712854 | 35025567 |
| HLaccGula1 | Accipiter gularis | Japanese sparrowhawk | Melierax gularis | 258530 | Aves; Neognathae; Neo | GCA_046127185.1 | NCBI | Aguhap1 | Chromosome | 18.12.24 | Nanjing Normal University | 120487 | 43192241 |
| HLaccHio1 | Accipiter hiogaster | Variable goshawk | | 2868207 | Aves; Neognathae; Neo | GCA_024363185.1 | NCBI | ASM2436318v1 | Scaffold | 21.07.22 | Iridian Genomes | 10998 | 36339272 |
| HLaccMela1 | Accipiter melanochlamys | Black-mantled goshawk | Urospizias melanoc | 387799 | Aves; Neognathae; Neo | GCA_027497775.1 | NCBI | ASM2749777v1 | Scaffold | 30.12.22 | Iridian Genomes | 17712854 | 35025567 |
| HLaccNisu1A | Accipiter nisus | Eurasian sparrowhawk | Falco nisus | 211598 | Aves; Neognathae; Neo | GCA_978019825.1 | NCBI | bAccNis1.hap1.1 | Chromosome | 01.02.26 | WELLCOME SANGER INST | 3865455 | 44142104 |
| HLacrJav1 | Acridotheres javanicus | Javan myna | Acridotheres fuscus | 451385 | Aves; Neognathae; Neo | GCA_002849675.1 | NCBI | ASM284967v1 | Scaffold | 02.01.18 | National University of Singap | 144184 | 5538430 |
| HLacrTris1 | Acridotheres tristis | Common myna | Paradisea tristis,Stu | 279927 | Aves; Neognathae; Neo | GCA_027559615.1 | NCBI | bAcrTri1.pri | Chromosome | 09.01.23 | Vertebrate Genomes Project | 7308823 | 75254055 |
| HLacrAru1 | Acrocephalus arundinaceus | great reed warbler | | 39621 | Aves; Neognathae; Neo | GCA_013398685.1 | NCBI | ASM1339868v1 | Scaffold | 10.07.20 | B10K Consortium | 92557 | 336459 |
| HLacrAru2 | Acrocephalus arundinaceus | Great reed warbler | Turdus arundinaceu | 39621 | Aves; Neognathae; Neo | GCA_021534815.1 | NCBI | ASM2153481v1 | Scaffold | 20.01.22 | Lund Unviersity | 6141892 | 21448883 |
| HLacrDume1 | Acrocephalus dumetorum | Blyths reed warbler | | 68474 | Aves; Neognathae; Neo | GCA_977968035.1 | NCBI | B10K-D-DBG-42 | Scaffold | 03.02.26 | B10K project | 127522 | 13741675 |
| HLacrFamKin1 | Acrocephalus familiaris kingi | Nihoa millerbird | Tatare familiaris | 481813 | Aves; Neognathae; Neo | GCA_022441285.1 | NCBI | AcrFamKingi1.0 | Scaffold | 02.03.22 | Smithsonian National Zoolog | 102588 | 3600977 |
| HLacrMela1 | Acrocephalus melanopogon | Moustached warbler | Sylvia melanopogo | 68470 | Aves; Neognathae; Neo | GCA_045783595.1 | NCBI | ASM4578359v1 | Scaffold | 06.12.24 | Bird 10,000 Genomes (B10K | 137750 | 7134027 |
| HLacrPalu1 | Acrocephalus paludicola | aquatic warbler | Sylvia paludicola | 68471 | Aves; Neognathae; Neo | GCA_965285925.1 | NCBI | bAcrPal2.1 | Chromosome | 07.07.25 | WELLCOME SANGER INST | 27615808 | 76810945 |
| HLacrScho1 | Acrocephalus schoenobaenus | Sedge warbler | Motacilla schoenob | 52609 | Aves; Neognathae; Neo | GCA_045838425.1 | NCBI | ASM4583842v1 | Scaffold | 09.12.24 | Bird 10,000 Genomes (B10K | 155472 | 15450051 |
| HLacrScho2A | Acrocephalus schoenobaenus | Sedge warbler | Motacilla schoenob | 52609 | Aves; Neognathae; Neo | GCA_987194055.1 | NCBI | bAcrSch1.hap1.1 | Chromosome | 08.09.26 | WELLCOME SANGER INST | 7134917 | 63841902 |
| HLacrSciSci1 | Acrocephalus scirpaceus scirp | Eurasian reed warbler | Turdus scirpaceus, | 126889 | Aves; Neognathae; Neo | GCA_910950805.1 | NCBI | RW_assembly | Chromosome | 16.08.21 | University of Oslo | 12742779 | 74438198 |
| HLacrSech1 | Acrocephalus sechellensis | Seychelles warbler | Ellisia sechellensis | 68481 | Aves; Neognathae; Neo | GCA_977063075.1 | NCBI | Seychelles_warbler_referenc | Chromosome | 04.07.26 | Seychelles Warbler Project | 5298517 | 75128064 |
| HLactHypo1 | Actitis hypoleucos | Common sandpiper | Tringa hypoleucos | 320702 | Aves; Neognathae; Neo | GCA_045788345.1 | NCBI | ASM4578834v1 | Scaffold | 06.12.24 | Bird 10,000 Genomes (B10K | 214846 | 20815268 |
| HLaegCau1 | Aegithalos caudatus | Northern long-tailed tit | Long-tailed Tit | 73327 | Aves; Neognathae; Neo | GCA_013389925.1 | NCBI | ASM1338992v1 | Scaffold | 06.07.20 | B10K Consortium | 34055 | 311465 |
| HLaegCaud2A | Aegithalos caudatus | Northern long-tailed tit | Parus caudatus,Lo | 73327 | Aves; Neognathae; Neo | GCA_977066295.1 | NCBI | bAegCau2.hap1.1 | Chromosome | 28.11.25 | WELLCOME SANGER INST | 8444000 | 73711400 |
| HLaegAlbe1A | Aegotheles albertisi | Mountain owlet-nightjar | | 48277 | Aves; Neognathae; Neo | GCA_039906565.1 | NCBI | bAegAlb1.hap1 | Chromosome | 31.05.24 | Vertebrate Genomes Project | 9620782 | 46898397 |
| HLaegBen1 | Aegotheles bennettii | Bennetts owlet nightjar | | 48278 | Aves; Neognathae; Neo | GCA_013398125.1 | NCBI | ASM1339812v1 | Scaffold | 10.07.20 | B10K Consortium | 65833 | 324808 |
| HLagaFisc1 | Agapornis fischeri | Fischers lovebird | | 60463 | Aves; Neognathae; Neo | GCA_051622115.1 | NCBI | AgFisc1.0 | Chromosome | 30.07.25 | Southwest University | 64946157 | 75117306 |
| HLagaLili1 | Agapornis lilianae | Lilians lovebird | | 60464 | Aves; Neognathae; Neo | GCA_035222285.1 | NCBI | ASM3522228v1 | Scaffold | 08.01.24 | Iridian Genomes | 15867 | 27332 |
| HLagaNigr1 | Agapornis nigrigenis | black-cheeked lovebird | | 60465 | Aves; Neognathae; Neo | GCA_035041115.1 | NCBI | ASM3504111v1 | Scaffold | 03.01.24 | Iridian Genomes | 66169 | 81463 |
| HLagaNigr2A | Agapornis nigrigenis | Black-cheeked lovebird | | 60465 | Aves; Neognathae; Neo | GCA_988293145.1 | NCBI | bAgaNig1.hap1.1 | Chromosome | 01.10.26 | WELLCOME SANGER INST | 66352921 | 75660746 |
| HLagaPers1 | Agapornis personatus | Yellow-collared lovebird | Agapornis persona | 60466 | Aves; Neognathae; Neo | GCA_034783155.1 | NCBI | ASM3478315v1 | Scaffold | 28.12.23 | Iridian Genomes | 15928 | 27927 |
| HLagaRos1 | Agapornis roseicollis | peach-faced lovebird | rosy-cheeked loveb | 60468 | Aves; Neognathae; Neo | GCA_002631895.1 | NCBI | ASM263189v1 | Scaffold | 23.10.17 | North West University | 28585 | 118346 |
| HLagePho3 | Agelaius phoeniceus | red-winged blackbird | Oriolus phoeniceus | 39638 | Aves; Neognathae; Neo | GCF_020745825.1 | NCBI | Agelaius phoeniceus 1.1 | Chromosome | 15.03.23 | Brood Parasitic Bird Genome | 22833505 | 36435137 |
| HLagePhoe4A | Agelaius phoeniceus | Red-winged blackbird | Oriolus phoeniceus | 39638 | Aves; Neognathae; Neo | GCF_051311805.1 | NCBI | bAgePho1.hap1 | Chromosome | 14.07.25 | Vertebrate Genomes Project | 30085171 | 73898474 |
| HLageTri2 | Agelaius tricolor | tricolored blackbird | Icterus tricolor | 9191 | Aves; Neognathae; Neo | GCA_023055355.1 | NCBI | bAgeTri1.0.p | Scaffold | 19.04.22 | UCLA | 22601135 | 47739980 |
| HLaixGal1 | Aix galericulata | mandarin duck | Anas galericulata | 8832 | Aves; Neognathae; Gall | GCA_024635365.1 | NCBI | ASM2463536v1 | Scaffold | 16.08.22 | Academia Sinica | 77396 | 78198423 |
| HLaixSpon1 | Aix sponsa | Wood duck | Anas sponsa | 8833 | Aves; Neognathae; Gall | GCA_051175885.1 | NCBI | bAixSpo1_p1.1 | Contig | 02.07.25 | Canada's national platform f | 5242973 | 5242973 |
| HLalaArv1 | Alauda arvensis | Eurasian skylark | | 88112 | Aves; Neognathae; Neo | GCA_902810485.1 | NCBI | skylark_genome | Scaffold | 13.03.20 | UNIVERSITY OF EDINBUR | 79699 | 1430931 |
| HLalaArve2A | Alauda arvensis | Eurasian skylark | | 88112 | Aves; Neognathae; Neo | GCA_987194035.1 | NCBI | bAlaArv1.hap1.1 | Chromosome | 02.09.26 | WELLCOME SANGER INST | 72629796 | 72629796 |
| HLalaChe1 | Alaudala cheleensis | Asian short-toed lark | Calandrella cheleen | 670337 | Aves; Neognathae; Neo | GCA_013398995.1 | NCBI | ASM1339899v1 | Scaffold | 10.07.20 | B10K Consortium | 96766 | 398825 |
| HLalcTor1 | Alca torda | razorbill | Tordalk | 28689 | Aves; Neognathae; Neo | GCA_008658365.1 | NCBI | bAlcTor1 primary | Chromosome | 10.10.19 | G10K | 18221265 | 84526827 |
| HLalcAtth1A | Alcedo atthis | Common kingfisher | Gracula atthis,river | 36245 | Aves; Neognathae; Neo | GCA_987195655.1 | NCBI | bAlcAtt1.hap1.1 | Chromosome | 08.09.26 | WELLCOME SANGER INST | 10476209 | 25903811 |
| HLalcPoio1 | Alcippe poioicephala | Brown-cheeked fulvetta | Thimalia poioicepha | 181645 | Aves; Neognathae; Neo | GCA_056882765.1 | NCBI | bAlcPoi1.1 | Scaffold | 24.04.26 | Indian Institute of Science Ed | 1213727 | 1215165 |
| HLaleRuf1 | Aleadryas rufinucha | rufous-naped whistler | Pachycephala rufin | 461220 | Aves; Neognathae; Neo | GCA_013397815.1 | NCBI | ASM1339781v1 | Scaffold | 10.07.20 | B10K Consortium | 90297 | 367770 |
| HLaleChuk1 | Alectoris chukar | Chukar partridge | Perdix chukar | 9078 | Aves; Neognathae; Gall | GCA_035666275.1 | NCBI | chu_hap1.0 | Chromosome | 17.01.24 | Shanghai Jiao Tong Univers | 1069603 | 93605039 |
| HLaleGrae1 | Alectoris graeca | Rock partridge | Perdix graeca | 40178 | Aves; Neognathae; Gall | GCA_965278835.1 | NCBI | bAleGra1.1 | Chromosome | 31.05.25 | NBIS (National Bioinformatic | 43679502 | 97991491 |
| HLaleMagn1 | Alectoris magna | Przewalskis partridge | Caccabis magna | 40179 | Aves; Neognathae; Gall | GCA_030625065.1 | NCBI | ASM3062506v1 | Chromosome | 08.08.23 | Yantai University | 23345045 | 77158717 |
| HLalcRuf1 | Alectoris rufa | red-legged partridge | Tetrao rufus | 9079 | Aves; Neognathae; Gall | GCA_019345075.1 | NCBI | ASM1934507v1 | Scaffold | 26.07.21 | CIBIO/InBIO- University of P | 97167 | 11577318 |
| HLaleRufa2A | Alectoris rufa | Red-legged partridge | Tetrao rufus | 9079 | Aves; Neognathae; Gall | GCA_987193675.1 | NCBI | bAleRuf2.hap1.1 | Chromosome | 09.09.26 | WELLCOME SANGER INST | 95927540 | 95927540 |
| HLaleLath1 | Alectura lathami | Australian brush-turkey | | 81907 | Aves; Neognathae; Gall | GCA_013399715.1 | NCBI | ASM1339971v1 | Scaffold | 10.07.20 | B10K Consortium | 18430 | 229397 |
| HLaloBec1 | Alopecoenas beccarii | Western bronze ground-dove | Gallicolumba becca | 262131 | Aves; Neognathae; Neo | GCA_013399365.1 | NCBI | ASM1339936v1 | Scaffold | 10.07.20 | B10K Consortium | 126523 | 674421 |
| HLaloAegy1A | Alopochen aegyptiaca | Egyptian goose | Anas aegyptiaca,A | 30382 | Aves; Neognathae; Gall | GCA_965278175.1 | NCBI | bAloAeg2.hap1.1 | Chromosome | 08.05.25 | WELLCOME SANGER INST | 4748427 | 79723726 |
| HLamaAes1 | Amazona aestiva | blue-fronted amazon | | 12930 | Aves; Neognathae; Neo | GCA_001420675.1 | NCBI | ASM142067v1 | Scaffold | 30.10.15 | LNCC | 26171 | 1281105 |
| HLamaCol1 | Amazona collaria | yellow-billed parrot | | 241587 | Aves; Neognathae; Neo | GCA_003947215.1 | NCBI | ASM394721v1 | Scaffold | 14.12.18 | Weill Cornell Medicine | 208912 | 13267695 |
| HLamaGui1 | Amazona guildingii | Saint Vincent amazon | | 175529 | Aves; Neognathae; Neo | GCA_013399615.1 | NCBI | ASM1339961v1 | Scaffold | 10.07.20 | B10K Consortium | 61007 | 275649 |
| HLamaOchr1A | Amazona ochrocephala | Yellow-crowned parrot | Psittacus ochrocep | 151761 | Aves; Neognathae; Neo | GCA_039720435.1 | NCBI | bAmaOch1.hap1 | Chromosome | 24.05.24 | Vertebrate Genomes Project | 14879228 | 92674118 |
| amaVit1 | Amazona vittata | Puerto Rican parrot | Psittacus vittatus | 241585 | Aves; Neognathae; Neo | GCA_000332375.1 | NCBI | AV1 | Scaffold | 22.01.13 | Puerto Rican Parrot Genome | 6904 | 19239 |

### Supplementary Table 8: Bird genomes aligned to the zebra finch T2T assembly.

The reference species is in bold.

| Assembly name | Species | Common name | Other species names | Species Taxonomy ID | Taxonomic Lineage | NCBI accession | Source of assembly | NCBI assembly name | NCBI assembly status | Submission date | Submitter organization | contig N50 (bp) | scaffold N50 (bp) |
|---|---|---|---|---|---|---|---|---|---|---|---|---|---|
| HLamaBras1 | Amazonetta brasiliensis | Brazilian duck | Anas brasiliensis | 75867 | Aves; Neognathae; Gall | GCA_038381965.1 | NCBI | ASM3838196v1 | Scaffold | 18.04.24 | Iridian Genomes | 38439 | 75223119 |
| HLambSub1 | Amblyornis subalaris | streaked bowerbird | striped bowerbird | 34926 | Aves; Neognathae; Neo | GCA_018881555.1 | NCBI | ASM1888155v1 | Scaffold | 14.06.21 | Swedish Museum of Natural | 695827 | 5791924 |
| HLammSavPra1 | Ammodramus savannarum pra | grasshopper sparrow | Fringilla savannaru | 2860302 | Aves; Neognathae; Neo | GCA_020466415.1 | NCBI | ASM2046641v1 | Scaffold | 13.10.21 | University of Florida | 68851 | 68240656 |
| HLammCau1 | Ammospiza caudacuta | saltmarsh sparrow | Oriolus caudacutus | 2857398 | Aves; Neognathae; Neo | GCF_027887145.1 | NCBI | bAmmCau1.pri | Chromosome | 18.01.23 | Vertebrate Genomes Project | 8252193 | 78443464 |
| HLammMariMar1 | Ammospiza maritima maritima | seaside sparrow | Fringilla maritima m | 3111550 | Aves; Neognathae; Neo | GCA_036010785.1 | NCBI | bAmmMar1.pri | Chromosome | 24.01.24 | Vertebrate Genomes Project | 8735889 | 67791739 |
| HLammNel1 | Ammospiza nelsoni | Nelsons sparrow | Ammodromus cauc | 2857394 | Aves; Neognathae; Neo | GCF_027579445.1 | NCBI | bAmmNel1.pri | Chromosome | 09.01.23 | Vertebrate Genomes Project | 12036358 | 74723840 |
| HLanaNivo1 | Anarhynchus nivosus | Snowy plover | Aegialitis nivosa,Ch | 985688 | Aves; Neognathae; Neo | GCA_043789995.1 | NCBI | bChaNiv1.0.p | Scaffold | 24.10.24 | University of California, Sant | 26317920 | 85629357 |
| HLanaAcu1 | Anas acuta | Northern pintail | pintail,common pint | 28680 | Aves; Neognathae; Gall | GCF_963932015.1 | NCBI | bAnaAcu1.1 | Chromosome | 07.02.24 | WELLCOME SANGER INST | 3416933 | 76435830 |
| HLanaBaha1 | Anas bahamensis | white-cheeked pintail | | 75834 | Aves; Neognathae; Gall | GCA_038381715.1 | NCBI | ASM3838171v1 | Scaffold | 18.04.24 | Iridian Genomes | 9633 | 76845102 |
| HLanaBern1 | Anas bernieri | Berniers teal | Querquedula bernie | 75835 | Aves; Neognathae; Gall | GCA_032165215.1 | NCBI | ASM3216521v1 | Scaffold | 28.09.23 | Iridian Genomes | 42853 | 80193075 |
| HLanaCape1 | Anas capensis | Cape teal | cape widgeon | 8837 | Aves; Neognathae; Gall | GCA_032357685.1 | NCBI | ASM3235768v1 | Scaffold | 04.10.23 | Iridian Genomes | 9950 | 64715642 |
| HLanaCrec1 | Anas crecca | Common teal | Eurasian teal,Europ | 75839 | Aves; Neognathae; Gall | GCA_036873605.1 | NCBI | ASM3687360v1 | Scaffold | 26.02.24 | Iridian Genomes | 32370 | 79881237 |
| HLanaMell1 | Anas melleri | Mellers duck | | 75852 | Aves; Neognathae; Gall | GCA_052075425.1 | NCBI | ASM5207542v1 | Scaffold | 16.08.25 | Iridian Genomes | 1864 | 29552448 |
| HLanaPla3 | Anas platyrhynchos | Mallard | Anas domesticus,A | 8839 | Aves; Neognathae; Gall | GCF_015476345.1 | NCBI | ZJU1.0 | Chromosome | 23.11.20 | Zhejiang University | 5679408 | 76269206 |
| HLanaPlat4A | Anas platyrhynchos | Mallard | mallard duck,Anas | 8839 | Aves; Neognathae; Gall | GCA_964188345.1 | NCBI | bAnaPla2.hap1.1 | Chromosome | 21.06.24 | WELLCOME SANGER INST | 3518761 | 69288905 |
| HLanaPla2 | Anas platyrhynchos platyrhync | common mallard | northern mallard,Be | 8840 | Aves; Neognathae; Gall | GCA_002743455.1 | NCBI | CAU_duck1.0 | Chromosome | 03.11.17 | China Agricultural University | 88037 | 74988519 |
| HLanaZon1 | Anas zonorhyncha | Eastern spot-billed duck | Chinese spot-billed | 75864 | Aves; Neognathae; Gall | GCA_002224875.1 | NCBI | ASM222487v1 | Scaffold | 25.07.17 | BGI | 33496 | 2077029 |
| HLanhAnh1 | Anhinga anhinga | American anhinga | | 56067 | Aves; Neognathae; Neo | GCA_013396435.1 | NCBI | ASM1339643v1 | Scaffold | 10.07.20 | B10K Consortium | 25978 | 337495 |
| HLanoHya1 | Anodorhynchus hyacinthinus | hyacinth macaw | Psittacus hyacinthin | 51900 | Aves; Neognathae; Neo | GCA_009936445.1 | NCBI | ASM993644v1 | Scaffold | 27.01.20 | IRIDIAN GENOMES | 88936 | 3229032 |
| HLanoDidi1 | Anomalopteryx didiformis | Little bush moa | Dinornis didiformis | 8811 | Aves; Palaeognathae; D | GCA_006937325.1 | NCBI | anoDid_nucDNA_orig | Scaffold | 12.07.19 | Harvard University | 824 | 3350051 |
| HLanoImb2 | Anomalospiza imberbis | Cuckoo finch | Crithagra imberbis | 187417 | Aves; Neognathae; Neo | GCA_031753505.1 | NCBI | ASM3175350v1 | Chromosome | 22.09.23 | Brood Parasitic Bird Genome | 12312023 | 72455167 |
| HLansAlbi1A | Anser albifrons | White-fronted goose | Branta albifrons | 50365 | Aves; Neognathae; Gall | GCA_976913865.1 | NCBI | bAnsAlb1.hap1.1 | Chromosome | 26.10.25 | WELLCOME SANGER INST | 1821908 | 62180537 |
| HLansAnse1A | Anser anser | Domestic goose | Anas anser,graylag | 8843 | Aves; Neognathae; Gall | GCA_964211835.1 | NCBI | bAnsAns1.hap1.1 | Chromosome | 31.07.24 | WELLCOME SANGER INST | 2674135 | 78965412 |
| HLansBra1 | Anser brachyrhynchus | Pink-footed goose | | 132585 | Aves; Neognathae; Gall | GCA_002592135.1 | NCBI | ASM259213v1 | Scaffold | 19.10.17 | Aarhus University, Denmark | 97462 | 4974386 |
| HLansBrac2 | Anser brachyrhynchus | Pink-footed goose | | 132585 | Aves; Neognathae; Gall | GCA_964034855.1 | NCBI | bAnsBra1.1 | Chromosome | 27.04.24 | WELLCOME SANGER INST | 2049950 | 79251119 |
| HLansCyg2 | Anser cygnoides | Swan goose | Chinese goose,whi | 8845 | Aves; Neognathae; Gall | GCA_013030995.1 | NCBI | ASM1303099v1 | Scaffold | 11.05.20 | Poultry Science Institute | 1849874 | 33116532 |
| HLansCygn3 | Anser cygnoides | Swan goose | Anas cygnoid,white | 8845 | Aves; Neognathae; Gall | GCF_040182565.1 | NCBI | Taihu_goose_T2T_genome | Chromosome | 14.06.24 | Jiangsu Agri-animal Husban | 39655246 | 81007908 |
| HLansEryt1A | Anser erythropus | Lesser white-fronted goose | Anas erythropus | 132586 | Aves; Neognathae; Gall | GCA_965277985.1 | NCBI | bAnsEry1.hap1.1 | Chromosome | 04.05.25 | WELLCOME SANGER INST | 2382381 | 80247187 |
| HLansFaba1 | Anser fabalis | Taiga bean goose | Anser albifrons faba | 132587 | Aves; Neognathae; Gall | GCA_965250395.1 | NCBI | bAnsFab1.1 | Chromosome | 20.04.25 | WELLCOME SANGER INST | 2200672 | 78817196 |
| HLansInd1 | Anser indicus | Bar-headed goose | Eulabia indica,Eula | 8846 | Aves; Neognathae; Gall | GCA_006229135.1 | NCBI | ASM622913v1 | Scaffold | 11.06.19 | State Key Laboratory of Plat | 120377 | 10094206 |
| HLansSem1 | Anseranas semipalmata | magpie goose | | 8851 | Aves; Neognathae; Gall | GCA_013399115.1 | NCBI | ASM1339911v1 | Scaffold | 10.07.20 | B10K Consortium | 53214 | 628312 |
| HLantMin1 | Anthoscopus minutus | Southern penduline tit | Sylvia minuta | 156561 | Aves; Neognathae; Neo | GCA_013399455.1 | NCBI | ASM1339945v1 | Scaffold | 10.07.20 | B10K Consortium | 49651 | 108848 |
| HLantCerv1 | Anthus cervinus | Red-throated pipit | Motacilla cervina | 45805 | Aves; Neognathae; Neo | GCA_982556215.1 | NCBI | B10K-DU-022-50 | Scaffold | 29.04.26 | Center for Evolutionary Holo | 131128 | 10608801 |
| HLantPetr1 | Anthus petrosus | European rock pipit | Alauda petrosa | 45801 | Aves; Neognathae; Neo | GCA_045784945.1 | NCBI | ASM4578494v1 | Scaffold | 06.12.24 | Bird 10,000 Genomes (B10K | 197839 | 17879394 |
| HLantPetr2A | Anthus petrosus | European rock pipit | Alauda petrosa | 45801 | Aves; Neognathae; Neo | GCA_987193735.1 | NCBI | bAntPet1.hap1.1 | Chromosome | 08.09.26 | WELLCOME SANGER INST | 38843627 | 38843627 |
| HLantPrat1A | Anthus pratensis | Meadow pipit | Alauda pratensis | 45803 | Aves; Neognathae; Neo | GCA_987193795.1 | NCBI | bAntPra1.hap1.1 | Chromosome | 08.09.26 | WELLCOME SANGER INST | 29121699 | 73457556 |
| HLantTriv1A | Anthus trivialis | Tree pipit | Alauda trivialis | 45804 | Aves; Neognathae; Neo | GCA_987193405.1 | NCBI | bAntTri1.hap1.1 | Chromosome | 03.09.26 | WELLCOME SANGER INST | 73846608 | 73846608 |
| capCar1 | Antrostomus carolinensis | Chuck-wills-widow | Caprimulgus carolin | 279965 | Aves; Neognathae; Neo | GCF_000700745.1 | NCBI | ASM70074v1 | Scaffold | 10.06.14 | BGI | 22156 | 46345 |
| apaVit1 | Apaloderma vittatum | bar-tailed trogon | Apaloderma francis | 57397 | Aves; Neognathae; Neo | GCF_000703405.1 | NCBI | ASM70340v1 | Scaffold | 16.06.14 | BGI | 28882 | 56673 |
| HLaphCali1A | Aphelocoma californica | Western scrub-jay | Aphelocoma coeru | 142466 | Aves; Neognathae; Neo | GCA_028536675.1 | NCBI | bAphCal1.0.hap1 | Scaffold | 07.02.23 | UCLA | 11534525 | 66144195 |
| HLaphCoe1 | Aphelocoma coerulescens | scrub jay | | 39617 | Aves; Neognathae; Neo | GCA_013398375.1 | NCBI | ASM1339837v1 | Scaffold | 10.07.20 | B10K Consortium | 133617 | 7634200 |
| HLaphInsu1 | Aphelocoma insularis | Santa Cruz jay | | 247969 | Aves; Neognathae; Neo | GCA_048182245.1 | NCBI | A.insularis_AI_1363_74537_ | Contig | 27.02.25 | Harvard University | 24220667 | 24220667 |
| HLaphWood1 | Aphelocoma woodhouseii | Woodhouses scrub-Jay | Aphelocoma califor | 247972 | Aves; Neognathae; Neo | GCA_048174545.1 | NCBI | A.woodhouseii_AW_365326_ | Contig | 27.02.25 | Harvard University | 23231059 | 23231059 |
| aptFor1 | Aptenodytes forsteri | emperor penguin | | 9233 | Aves; Neognathae; Neo | GCF_000699145.1 | NCBI | ASM69914v1 | Scaffold | 06.06.14 | BGI | 31730 | 5071598 |
| HLaptPat1 | Aptenodytes patagonicus | king penguin | Aptenodytes patago | 9234 | Aves; Neognathae; Neo | GCA_010087175.1 | NCBI | BGI_Apat.V1 | Scaffold | 31.01.20 | BGI-Shenzhen | 133461 | 2912628 |
| HLaptHaa1 | Apteryx haastii | Great spotted kiwi | | 8823 | Aves; Palaeognathae; A | GCA_003342985.1 | NCBI | aptHaa1 | Scaffold | 26.07.18 | Harvard University | 120127 | 1371329 |
| HLaptMant2A | Apteryx mantelli | North Island brown kiwi | | 2696672 | Aves; Palaeognathae; A | GCF_036417845.1 | NCBI | bAptMan1.hap1 | Chromosome | 06.02.24 | Vertebrate Genomes Project | 19797665 | 88095958 |
| aptMan1 | Apteryx mantelli mantelli | North Island brown kiwi | Apteryx australis m | 202946 | Aves; Palaeognathae; A | GCF_001039765.1 | NCBI | AptMant0 | Contig | 21.06.15 | MPI-EVA | 17252 | 5679020 |
| HLaptOwe1 | Apteryx owenii | little spotted kiwi | | 8824 | Aves; Palaeognathae; A | GCA_003342965.1 | NCBI | aptOwe1 | Scaffold | 26.07.18 | Harvard University | 138403 | 1622467 |
| HLaptRow1 | Apteryx rowi | Okarito brown kiwi | Apteryx rowii,Apter | 308060 | Aves; Palaeognathae; A | GCA_003343035.1 | NCBI | aptRow1 | Scaffold | 26.07.18 | Harvard University | 129376 | 1672276 |
| HLapuApu1 | Apus apus | common swift | swift,Eurasian swift | 8895 | Aves; Neognathae; Neo | https://www.biorxiv.org/c | https://www.biorxiv.org/content/10.1101/2024.08.30.610474v1 | | | 24.08.20 | | 35443559 | 115531037 |
| HLapuCaff1 | Apus caffer | White-rumped swift | Cypselus caffer | 1002741 | Aves; Neognathae; Neo | GCA_045787225.1 | NCBI | ASM4578722v1 | Scaffold | 06.12.24 | Bird 10,000 Genomes (B10K | 196189 | 14846650 |
| HLaquChrChr3 | Aquila chrysaetos chrysaetos | golden eagle | | 223781 | Aves; Neognathae; Neo | GCA_900496995.3 | NCBI | bAquChr1.3 | Chromosome | 31.07.20 | SC | 21924221 | 46934974 |
| HLaquNip1 | Aquila nipalensis | steppe eagle | Aquila rapax nipale | 193005 | Aves; Neognathae; Neo | GCA_024363155.1 | NCBI | ASM2436315v1 | Scaffold | 21.07.22 | Iridian Genomes | 28788 | 47036150 |
| HLaraAra1 | Ara ararauna | blue-and-yellow macaw | blue and gold maca | 9226 | Aves; Neognathae; Neo | GCA_010014805.1 | NCBI | ASM1001480v1 | Scaffold | 30.01.20 | IRIDIAN GENOMES | 128137 | 2859019 |
| HLaraArar2A | Ara ararauna | Blue-and-yellow macaw | Psittacus ararauna | 9226 | Aves; Neognathae; Neo | GCA_028858755.1 | NCBI | bAraAra1.hap1 | Chromosome | 24.02.23 | Vertebrate Genomes Project | 38811057 | 110438430 |
| HLaraChl1 | Ara chloropterus | red-and-green macaw | green-winged maca | 176013 | Aves; Neognathae; Neo | GCA_010014725.1 | NCBI | ASM1001472v1 | Scaffold | 30.01.20 | IRIDIAN GENOMES | 1535524 | 33226762 |
| HLaraGla2 | Ara glaucogularis | Blue-throated macaw | Ara caninde,Caninc | 303304 | Aves; Neognathae; Neo | GCA_013433245.1 | NCBI | TAMU_Btm_v1.0 | Scaffold | 21.07.20 | Texas A&M University | 11243935 | 63877199 |
| HLaraMil1 | Ara militaris | military macaw | | 57237 | Aves; Neognathae; Neo | GCA_010015965.1 | NCBI | ASM1001596v1 | Scaffold | 30.01.20 | IRIDIAN GENOMES | 177519 | 4054913 |

### Supplementary Table 8: Bird genomes aligned to the zebra finch T2T assembly.

The reference species is in bold.

| Assembly name | Species | Common name | Other species names | Species Taxonomy ID | Taxonomic Lineage | NCBI accession | Source of assembly | NCBI assembly name | NCBI assembly status | Submission date | Submitter organization | contig N50 (bp) | scaffold N50 (bp) |
|---|---|---|---|---|---|---|---|---|---|---|---|---|---|
| HLaraRub1 | Ara rubrogenys | red-fronted macaw | | 467030 | Aves; Neognathae; Neo | GCA_917880015.2 | NCBI | bAraRub1_ORGONE04 | Scaffold | 30.01.22 | IBE (Institut de Biologia Evo | 46382249 | 46382249 |
| HLaraGua1 | Aramus guarauna | limpkin | | 54356 | Aves; Neognathae; Neo | GCA_013400195.1 | NCBI | ASM1340019v1 | Scaffold | 10.07.20 | B10K Consortium | 62981 | 810609 |
| HLaraSol1 | Aratinga solstitialis | sun parakeet | Psittacus solstitialis | 176015 | Aves; Neognathae; Neo | GCA_902168055.1 | NCBI | ARATINGA-SOLSTITIALIS-A | Scaffold | 14.11.19 | INSTITUT DE BIOLOGIA EV | 236229 | 16980747 |
| HLaraWed1 | Aratinga weddellii | Weddells conure | Aratinga weddelli | 190661 | Aves; Neognathae; Neo | GCA_009867205.1 | NCBI | ASM986720v1 | Scaffold | 14.01.20 | IRIDIAN GENOMES | 124592 | 9081201 |
| HLarcCol1 | Archilochus colubris | Ruby throated hummingbird | ruby-throated humr | 190676 | Aves; Neognathae; Neo | GCA_023079485.1 | NCBI | ASM2307948v1 | Chromosome | 22.04.22 | Johns Hopkins University | 12033856 | 46260142 |
| HLardCine1 | Ardea cinerea | Grey heron | Fischreiher | 30390 | Aves; Neognathae; Neo | GCA_982553185.1 | NCBI | B10K-D-NHMO-84 | Scaffold | 03.05.26 | Center for Evolutionary Holo | 291988 | 9845750 |
| HLardCine2A | Ardea cinerea | Grey heron | Fischreiher | 30390 | Aves; Neognathae; Neo | https://genomeark.s3.am | https://genomeark.s3.amazonaws.com/index.html?prefix=species/ | | | 21.08.26 | | 70982289 | 84199254 |
| HLardGrav1 | Ardenna gravis | Great shearwater | Procellaria gravis,P | 37051 | Aves; Neognathae; Neo | GCA_045784155.1 | NCBI | ASM4578415v1 | Scaffold | 06.12.24 | Bird 10,000 Genomes (B10K | 211952 | 11567451 |
| HLardKor1 | Ardeotis kori | Kori bustard | | 89386 | Aves; Neognathae; Neo | GCA_013396375.1 | NCBI | ASM1339637v1 | Scaffold | 10.07.20 | B10K Consortium | 53368 | 639944 |
| HLareInt1 | Arenaria interpres | ruddy turnstone | turnstone,Tringa int | 54971 | Aves; Neognathae; Neo | GCA_013399435.1 | NCBI | ASM1339943v1 | Scaffold | 10.07.20 | B10K Consortium | 48252 | 181329 |
| HLargSqua1 | Argya squamiceps | Arabian babbler | Malurus squamicep | 1156349 | Aves; Neognathae; Neo | GCA_037834095.1 | NCBI | ASM3783409v1 | Scaffold | 29.03.24 | Iridian Genomes | 48384 | 72073535 |
| HLartBel1 | Artemisiospiza belli | sage sparrow | Emberiza belli,Amp | 198938 | Aves; Neognathae; Neo | GCA_021963965.1 | NCBI | bArtBel1.0.p | Scaffold | 04.02.22 | UCLA | 8253817 | 17082054 |
| HLasaScu1 | Asarcornis scutulata | White winged duck | | 75869 | Aves; Neognathae; Gall | GCA_013398475.1 | NCBI | ASM1339847v1 | Scaffold | 10.07.20 | B10K Consortium | 91211 | 5635001 |
| HLastGent1 | Astur gentilis | Northern goshawk | Falco gentilis,Habic | 8957 | Aves; Neognathae; Neo | GCA_929443795.2 | NCBI | bAccGen1.2 | Chromosome | 27.10.22 | WELLCOME SANGER INST | 17712854 | 35025567 |
| HLathCun1 | Athene cunicularia | burrowing owl | Speotyto cuniculari | 194338 | Aves; Neognathae; Neo | GCA_003259725.1 | NCBI | athCun1 | Scaffold | 21.06.18 | Stefan Boerno's shared subr | 64091 | 42147404 |
| HLathNoct1A | Athene noctua | Little owl | Strix noctua | 126797 | Aves; Neognathae; Neo | GCA_965140245.1 | NCBI | bAthNoc1.hap1.1 | Chromosome | 13.02.25 | WELLCOME SANGER INST | 4050372 | 86326089 |
| HLatlFusc1A | Atlapetes fuscoolivaceus | Dusky-headed brushfinch | | 2527820 | Aves; Neognathae; Neo | GCA_060712285.1 | NCBI | bAtlFus2.hap1 | Chromosome | 01.09.26 | Vertebrate Genomes Project | 18901360 | 80787774 |
| HLatrCla1 | Atrichornis clamosus | Noisy scrubbird | | 449594 | Aves; Neognathae; Neo | GCA_013400975.1 | NCBI | ASM1340097v1 | Scaffold | 10.07.20 | B10K Consortium | 125279 | 147592 |
| HLaytAmer1 | Aythya americana | Redhead | Nyroca americana,. | 30385 | Aves; Neognathae; Gall | GCA_049176275.1 | NCBI | ASM4917627v1 | Scaffold | 29.03.25 | Iridian Genomes | 23270 | 75991457 |
| HLaytBaer1 | Aythya baeri | Baers pochard | Anas baeri,Aythya | 1177618 | Aves; Neognathae; Gall | GCA_026413565.1 | NCBI | ASM2641356v1 | Chromosome | 27.11.22 | Collage of Life Science | 29098202 | 85749954 |
| HLaytFeri1A | Aythya ferina | Common pochard | Anas ferina,pochar | 219593 | Aves; Neognathae; Gall | GCA_964211825.1 | NCBI | bAytFer1.hap1.1 | Chromosome | 31.07.24 | WELLCOME SANGER INST | 4150808 | 79844515 |
| HLaytFul1 | Aythya fuligula | tufted duck | | 219594 | Aves; Neognathae; Gall | GCA_009819795.1 | NCBI | bAytFul2.pri | Chromosome | 31.12.19 | Vertebrate Genomes Project | 17816505 | 85905639 |
| HLaytMari1A | Aythya marila | Greater scaup | Anas marila | 189534 | Aves; Neognathae; Gall | GCA_965140915.1 | NCBI | bAytMar2.hap1.1 | Chromosome | 13.02.25 | WELLCOME SANGER INST | 3182246 | 77037309 |
| HLaytNyro1 | Aythya nyroca | Ferruginous duck | Anas nyroca | 197939 | Aves; Neognathae; Gall | GCA_052075125.1 | NCBI | ASM5207512v1 | Scaffold | 16.08.25 | Iridian Genomes | 6932 | 76982613 |
| HLbaeBico1A | Baeolophus bicolor | Tufted titmouse | Parus bicolor | 88114 | Aves; Neognathae; Neo | GCA_055754725.1 | NCBI | bBaeBic1.hap1 | Chromosome | 09.03.26 | Vertebrate Genomes Project | 6803303 | 74378943 |
| HLbalRegGib2 | Balearica regulorum gibbericep | East African grey crowned-crane | Balearica pavonina | 100784 | Aves; Neognathae; Neo | GCA_011004875.1 | NCBI | bBalReg1.pri | Chromosome | 05.03.20 | Vertebrate Genomes Project | 23326060 | 82577926 |
| HLbamTho1 | Bambusicola thoracicus | Chinese bamboo-partridge | Perdix thoracica,Ba | 9083 | Aves; Neognathae; Gall | GCA_002909625.1 | NCBI | Bthov1.0 | Scaffold | 31.01.18 | University of Florida | 10597 | 13160 |
| HLbarMar1 | Baryphthengus martii | Rufous motmot | | 176943 | Aves; Neognathae; Neo | GCA_013396935.1 | NCBI | ASM1339693v1 | Scaffold | 10.07.20 | B10K Consortium | 70136 | 225352 |
| HLbomGar1 | Bombycilla garrulus | bohemian waxwing | Bombycilla garrula, | 125297 | Aves; Neognathae; Neo | GCA_013400315.1 | NCBI | ASM1340031v1 | Scaffold | 10.07.20 | B10K Consortium | 64047 | 615058 |
| HLbotLent1 | Botaurus lentiginosus | American bittern | Ardea lentiginosa | 110661 | Aves; Neognathae; Neo | GCA_982554215.1 | NCBI | B10K-D-CUMV-8 | Scaffold | 03.05.26 | Center for Evolutionary Holo | 160292 | 884859 |
| HLbraAtr1 | Brachypodius atriceps | black-headed bulbul | Pycnonotus atricep | 182895 | Aves; Neognathae; Neo | GCA_013398615.1 | NCBI | ASM1339861v1 | Scaffold | 10.07.20 | B10K Consortium | 85408 | 17537833 |
| HLbraLep1 | Brachypteracias leptosomus | short-legged ground-roller | Colaris leptosomus | 135165 | Aves; Neognathae; Neo | GCA_013401335.1 | NCBI | ASM1340133v1 | Scaffold | 10.07.20 | B10K Consortium | 40314 | 130665 |
| HLbraCan1 | Branta canadensis | Canada goose | Anser canadensis | 8853 | Aves; Neognathae; Gall | GCA_006130075.1 | NCBI | GSC_cangoose_1.0 | Scaffold | 05.06.19 | Canada's Genomic Enterpris | 220846 | 15516710 |
| HLbraCana2 | Branta canadensis | Canada goose | Anser canadensis,A | 8853 | Aves; Neognathae; Gall | GCA_965231335.1 | NCBI | bBraCan1.1 | Chromosome | 29.03.25 | WELLCOME SANGER INST | 3892771 | 78989891 |
| HLbraHutc1 | Branta hutchinsii | Cackling goose | Anser hutchinsii,Bra | 371860 | Aves; Neognathae; Gall | GCA_032270845.1 | NCBI | ASM3227084v1 | Scaffold | 02.10.23 | Iridian Genomes | 6334 | 83206430 |
| HLbraLeuc1A | Branta leucopsis | Barnacle goose | Anas leucopsis | 184711 | Aves; Neognathae; Gall | GCA_965642265.1 | NCBI | bBraLeu2.hap1.1 | Chromosome | 19.07.25 | WELLCOME SANGER INST | 6988405 | 66377272 |
| HLbraRufi1 | Branta ruficollis | Red-breasted goose | Anser ruficollis | 184715 | Aves; Neognathae; Gall | GCA_045784505.1 | NCBI | ASM4578450v1 | Scaffold | 06.12.24 | Bird 10,000 Genomes (B10K | 86252 | 12640046 |
| HLbraSand1 | Branta sandvicensis | Nene | Anser sandvicensis | 56282 | Aves; Neognathae; Gall | GCA_051419555.1 | NCBI | ASM5141955v1 | Scaffold | 20.07.25 | Iridian Genomes | 43876 | 76761305 |
| HLbubBub1 | Bubo bubo | Eurasian eagle-owl | Eurasian eagle owl | 30461 | Aves; Neognathae; Neo | GCA_010303855.1 | NCBI | BubBub1.0 | Scaffold | 04.02.20 | GEROMICS | 37091 | 8019613 |
| HLbubSca1 | Bubo scandiacus | Snowy owl | Strix scandiaca,Nyc | 371907 | Aves; Neognathae; Neo | GCA_017315185.1 | NCBI | ASM1731518v1 | Scaffold | 09.03.21 | Canada's Genomic Enterpris | 196832 | 19757310 |
| HLbucCap1 | Bucco capensis | collared puffbird | | 135168 | Aves; Neognathae; Neo | GCA_013396975.1 | NCBI | ASM1339697v1 | Scaffold | 10.07.20 | B10K Consortium | 66968 | 338467 |
| HLbucCla1 | Bucephala clangula | Common goldeneye | Anas clangula | 107022 | Aves; Neognathae; Gall | GCA_964059595.1 | NCBI | bBucCla1.1 | Chromosome | 06.06.24 | WELLCOME SANGER INST | 4272793 | 66356865 |
| bucRhi1 | Buceros rhinoceros silvestris | Rhinoceros hornbill | | 175836 | Aves; Neognathae; Neo | GCF_000710305.1 | NCBI | ASM71030v1 | Scaffold | 25.06.14 | BGI | 14587 | 53203 |
| HLbucAby1 | Bucorvus abyssinicus | Abyssinian ground-hornbill | | 153643 | Aves; Neognathae; Neo | GCA_009769605.1 | NCBI | bBucAby1.pri | Chromosome | 23.12.19 | Vertebrate Genomes Project | 12039478 | 40274051 |
| HLbucLead1 | Bucorvus leadbeateri | Southern ground hornbill | Buceros leadbeate | 155086 | Aves; Neognathae; Neo | GCA_042477495.1 | NCBI | bBucLead | Chromosome | 03.10.24 | University of the Witwatersra | 574159 | 40451533 |
| HLburBis1 | Burhinus bistriatus | Double striped thick knee | | 240201 | Aves; Neognathae; Neo | GCA_013397275.1 | NCBI | ASM1339727v1 | Scaffold | 10.07.20 | B10K Consortium | 46939 | 409133 |
| HLburOed1 | Burhinus oedicnemus | Eurasian thick-knee | | 85105 | Aves; Neognathae; Neo | GCA_008921705.1 | NCBI | REN_Boedic_1.0 | Scaffold | 08.10.19 | International Fund for Houba | 93678 | 1937420 |
| HLbutBut1A | Buteo buteo | Common buzzard | Falco buteo | 30397 | Aves; Neognathae; Neo | GCA_964188355.1 | NCBI | bButBut1.hap1.1 | Chromosome | 21.06.24 | WELLCOME SANGER INST | 4249591 | 46961128 |
| HLbutJap1 | Buteo japonicus | Eastern buzzard | | 224669 | Aves; Neognathae; Neo | GCA_010312235.1 | NCBI | ButJap1.0 | Scaffold | 04.02.20 | GEROMICS | 36723 | 7468869 |
| HLbutRega1 | Buteo regalis | Ferruginous hawk | Archibuteo regalis | 223441 | Aves; Neognathae; Neo | GCA_037951015.2 | NCBI | bButReg1_p1.2 | Scaffold | 18.07.25 | Canada's national platform f | 36034577 | 47673586 |
| HLbutRufi1 | Buteo rufinus | Long-legged buzzard | Falco rufinus | 115134 | Aves; Neognathae; Neo | GCA_045784765.1 | NCBI | ASM4578476v1 | Scaffold | 06.12.24 | Bird 10,000 Genomes (B10K | 192469 | 16247038 |
| HLbutSund1A | Butorides sundevalli | Lava heron | Ardea sundevalli | 2767357 | Aves; Neognathae; Neo | GCA_057816235.1 | NCBI | bButSun1.hap1 | Chromosome | 01.06.26 | Vertebrate Genomes Project | 47187809 | 84146035 |
| HLbutVir1 | Butorides virescens | green heron | Ardea virescens | 110671 | Aves; Neognathae; Neo | GCA_017310255.1 | NCBI | ASM1731025v1 | Contig | 09.03.21 | Canada's Genomic Enterpris | 222988 | 222988 |
| HLcacLea1 | Cacatua leadbeateri | Major Mitchells cockatoo | Lophochroa leadbe | 471713 | Aves; Neognathae; Neo | GCA_010015045.1 | NCBI | ASM1001504v1 | Scaffold | 30.01.20 | IRIDIAN GENOMES | 516623 | 7891727 |
| HLcaiMos1 | Cairina moschata domestica | Muscovy Duck | Muscovy duck,mus | 1240228 | Aves; Neognathae; Gall | GCA_009194515.1 | NCBI | CaiMos1.0 | Chromosome | 25.11.19 | McDonnell Genome Institute | 89133 | 2417665 |
| HLcalLapp1 | Calcarius lapponicus | Lapland longspur | Fringilla lapponica | 135424 | Aves; Neognathae; Neo | GCA_039654755.1 | NCBI | RI_Cla_1.0 | Chromosome | 17.05.24 | The Roslin institute | 1995792 | 72367164 |
| HLcalOrn1 | Calcarius ornatus | Chestnut collared longspur | | 198940 | Aves; Neognathae; Neo | GCA_013397715.1 | NCBI | ASM1339771v1 | Scaffold | 10.07.20 | B10K Consortium | 52433 | 1242718 |
| HLcalAlba1A | Calidris alba | Sanderling | Trynga alba | 279936 | Aves; Neognathae; Neo | GCA_988426805.1 | NCBI | bCalAlb1.hap1.1 | Chromosome | 20.10.26 | WELLCOME SANGER INST | 44840226 | 56836651 |
| HLcalAlpi1A | Calidris alpina | Dunlin | Tringa alpina | 8919 | Aves; Neognathae; Neo | GCA_987196145.1 | NCBI | bCalAlp1.hap1.1 | Chromosome | 08.09.26 | WELLCOME SANGER INST | 35272565 | 39097143 |

### Supplementary Table 8: Bird genomes aligned to the zebra finch T2T assembly.

The reference species is in bold.

| Assembly name | Species | Common name | Other species names | Species Taxonomy ID | Taxonomic Lineage | NCBI accession | Source of assembly | NCBI assembly name | NCBI assembly status | Submission date | Submitter organization | contig N50 (bp) | scaffold N50 (bp) |
|---|---|---|---|---|---|---|---|---|---|---|---|---|---|
| HLcalCanu1 | Calidris canutus | Red knot | Tringa canutus | 227173 | Aves; Neognathae; Neo | GCA_045788245.1 | NCBI | ASM4578824v1 | Scaffold | 06.12.24 | Bird 10,000 Genomes (B10K | 243797 | 22117256 |
| HLcalFusc1 | Calidris fuscicollis | White-rumped sandpiper | Tringa fuscicollis | 279940 | Aves; Neognathae; Neo | GCA_045787265.1 | NCBI | ASM4578726v1 | Scaffold | 06.12.24 | Bird 10,000 Genomes (B10K | 180095 | 9472662 |
| HLcalHima1 | Calidris himantopus | Stilt sandpiper | Micropalama himar | 279938 | Aves; Neognathae; Neo | GCA_045788275.1 | NCBI | ASM4578827v1 | Scaffold | 06.12.24 | Bird 10,000 Genomes (B10K | 213545 | 11822840 |
| HLcalMari1 | Calidris maritima | Purple sandpiper | Tringa maritima | 28682 | Aves; Neognathae; Neo | GCA_045783535.1 | NCBI | ASM4578353v1 | Scaffold | 06.12.24 | Bird 10,000 Genomes (B10K | 203493 | 16310863 |
| HLcalMela1 | Calidris melanotos | Pectoral sandpiper | Tringa melanotos | 240202 | Aves; Neognathae; Neo | GCA_045783155.1 | NCBI | ASM4578315v1 | Scaffold | 06.12.24 | Bird 10,000 Genomes (B10K | 134332 | 1575096 |
| HLcalPug1 | Calidris pugnax | ruff | Pavoncella pugnax | 198806 | Aves; Neognathae; Neo | GCA_001431845.1 | NCBI | ASM143184v1 | Scaffold | 04.11.15 | BGI | 109237 | 10060041 |
| HLcalPyg1 | Calidris pygmaea | Spoon-billed sandpiper | Eurynorhynchus py | 425635 | Aves; Neognathae; Neo | GCA_003697955.1 | NCBI | ASM369795v1 | Scaffold | 30.10.18 | Adam Mickiewicz University | 189165 | 3136279 |
| HLcalRufi1 | Calidris ruficollis | Rufous-necked stint | Tringa ruficollis,red | 272047 | Aves; Neognathae; Neo | GCA_045782775.1 | NCBI | ASM4578277v1 | Scaffold | 06.12.24 | Bird 10,000 Genomes (B10K | 149537 | 2595176 |
| HLcalTemm1 | Calidris temminckii | Temmincks stint | Tringa temminckii | 328946 | Aves; Neognathae; Neo | GCA_045781935.1 | NCBI | ASM4578193v1 | Scaffold | 06.12.24 | Bird 10,000 Genomes (B10K | 107406 | 6761255 |
| HLcalWil1 | Callaeas wilsoni | North Island kokako | Glaucopis wilsoni,C | 1347786 | Aves; Neognathae; Neo | GCA_013398955.1 | NCBI | ASM1339895v1 | Scaffold | 10.07.20 | B10K Consortium | 118426 | 133026 |
| HLcalCalBru1 | Callipepla californica brunnesc | California quail | Tetrao californicus, | 2893758 | Aves; Neognathae; Gall | GCA_023055725.1 | NCBI | bCalCai1.0.a | Scaffold | 19.04.22 | UCLA | 3481594 | 12585889 |
| HLcalSqu1 | Callipepla squamata | scaled quail | | 9009 | Aves; Neognathae; Gall | GCA_002218305.1 | NCBI | ASM221830v1 | Scaffold | 13.07.17 | Texas A&M University | 154132 | 1035259 |
| HLcalLeuc1 | Callonetta leucophrys | Ringed teal | Anas leucophrys | 75871 | Aves; Neognathae; Gall | GCA_049176255.1 | NCBI | ASM4917625v1 | Scaffold | 29.03.25 | Iridian Genomes | 28540 | 75627000 |
| HLcalNic1 | Caloenas nicobarica | Nicobar pigeon | | 187106 | Aves; Neognathae; Neo | GCA_013398195.1 | NCBI | ASM1339819v1 | Scaffold | 10.07.20 | B10K Consortium | 72340 | 20885367 |
| HLcalNico2A | Caloenas nicobarica | Nicobar pigeon | Columba nicobarica | 187106 | Aves; Neognathae; Neo | GCF_036013445.1 | NCBI | bCalNic1.hap1 | Chromosome | 26.01.24 | Vertebrate Genomes Project | 25101800 | 79699707 |
| HLcalBor1 | Calonectris borealis | Corys shearwater | Calonectris kuhli bo | 1323832 | Aves; Neognathae; Neo | GCA_013401115.1 | NCBI | ASM1340111v1 | Scaffold | 10.07.20 | B10K Consortium | 63034 | 65340 |
| HLcalBor2 | Calonectris borealis | Corys shearwater | Puffinus diomedea | 1323832 | Aves; Neognathae; Neo | NCBI | NCBI | | | 19.08.24 | | 4109000 | 86671854 |
| HLcalBore3A | Calonectris borealis | Corys shearwater | Puffinus borealis,Pu | 1323832 | Aves; Neognathae; Neo | GCA_964195595.2 | NCBI | bCalBor7.hap1.2 | Chromosome | 24.07.24 | WELLCOME SANGER INST | 4142416 | 86023716 |
| HLcalAnn5 | Calypte anna | Annas hummingbird | | 9244 | Aves; Neognathae; Neo | GCA_003957555.1 | NCBI | bCalAnn1_v1.p | Chromosome | 16.05.19 | Vertebrate Genomes Project | 14522327 | 74081004 |
| HLcalVir1 | Calyptomena viridis | green broadbill | | 135972 | Aves; Neognathae; Neo | GCA_013390005.1 | NCBI | ASM1339000v1 | Scaffold | 06.07.20 | B10K Consortium | 40187 | 169242 |
| HLcamPar1 | Camarhynchus parvulus | Small tree finch | | 87175 | Aves; Neognathae; Neo | GCA_901933205.1 | NCBI | STF_HiC | Chromosome | 06.09.19 | UPPSALA UNIVERISTY | 16035651 | 70356807 |
| HLcamPro1 | Campylorhamphus procurvoide | Curve billed scythebill | | 190295 | Aves; Neognathae; Neo | GCA_013396655.1 | NCBI | ASM1339665v1 | Scaffold | 10.07.20 | B10K Consortium | 152160 | 1025016 |
| HLcapEur1 | Caprimulgus europaeus | Eurasian nightjar | common nightjar,Zi | 111811 | Aves; Neognathae; Neo | GCA_907165065.1 | NCBI | bCapEur3.1 | Chromosome | 17.05.21 | WELLCOME SANGER INST | 30622946 | 82614289 |
| HLcarCar1 | Cardinalis cardinalis | northern cardinal | | 98964 | Aves; Neognathae; Neo | GCA_014549065.1 | NCBI | CCar_1.0 | Scaffold | 15.09.20 | Harvard University | 133919 | 3635514 |
| HLcarCard1A | Carduelis carduelis | Eurasian goldfinch | Fringilla carduelis | 37600 | Aves; Neognathae; Neo | GCA_987197145.1 | NCBI | bCarCar1.hap1.1 | Chromosome | 08.09.26 | WELLCOME SANGER INST | 25863742 | 73323400 |
| HLcarCri1 | Cariama cristata | Red-legged seriema | | 54380 | Aves; Neognathae; Neo | GCA_009819825.1 | NCBI | bCarCri1.pri | Chromosome | 31.12.19 | Vertebrate Genomes Project | 13514148 | 30176635 |
| HLcarEryt1A | Carpodacus erythrinus | Common rosefinch | Erythrina erythrina, | 175930 | Aves; Neognathae; Neo | GCA_046618715.1 | NCBI | RF_hap1 | Contig | 14.01.25 | Harvard University | 12925667 | 12925667 |
| HLcasCas1 | Casuarius casuarius | southern cassowary | Australian cassowa | 8787 | Aves; Palaeognathae; C | GCA_003342895.1 | NCBI | casCas1 | Scaffold | 26.07.18 | Harvard University | 165721 | 3704890 |
| HLcasCas2 | Casuarius casuarius | southern cassowary | double-wattled cass | 8787 | Aves; Palaeognathae; C | GCA_013396415.1 | NCBI | ASM1339641v1 | Scaffold | 10.07.20 | B10K Consortium | 88589 | 5669588 |
| HLcasUnap1 | Casuarius unappendiculatus | Northern cassowary | | 1740858 | Aves; Palaeognathae; C | GCA_048898525.1 | NCBI | ASM4889852v1 | Scaffold | 25.03.25 | Iridian Genomes | 264 | 25221492 |
| HLcatBic1 | Catharus bicknelli | Bicknells thrush | Hylocichla aliciae b | 159580 | Aves; Neognathae; Neo | GCA_021437205.1 | NCBI | HU_Cbicknelli_1.0 | Scaffold | 11.01.22 | Harvard University | 28060 | 982944 |
| HLcatFus1 | Catharus fuscescens | veery | | 159581 | Aves; Neognathae; Neo | GCA_013398975.1 | NCBI | ASM1339897v1 | Scaffold | 10.07.20 | B10K Consortium | 56061 | 276328 |
| HLcatGutt1 | Catharus guttatus | Hermit thrush | Muscicapa guttata | 9185 | Aves; Neognathae; Neo | GCA_051295615.1 | NCBI | bCatGut1_p1.1 | Contig | 11.07.25 | Canada's national platform f | 1278345 | 1278345 |
| HLcatMin1 | Catharus minimus | Gray cheeked thrush | Turdus minimus | 159579 | Aves; Neognathae; Neo | GCA_021437185.1 | NCBI | HU_Cminimus_1.0 | Scaffold | 11.01.22 | Harvard University | 38559 | 1604676 |
| HLcatUst1 | Catharus ustulatus | Swainsons thrush | | 91951 | Aves; Neognathae; Neo | GCA_009819885.1 | NCBI | bCatUst1.pri | Chromosome | 31.12.19 | Vertebrate Genomes Project | 4908935 | 63528738 |
| HLcecDaur1 | Cecropis daurica | European red-rumped swallow | Hirundo daurica | 317158 | Aves; Neognathae; Neo | GCA_057381115.1 | NCBI | CecDau | Chromosome | 11.05.26 | Jinan University | 21243323 | 76989611 |
| HLcenMin1 | Centrocercus minimus | Gunnison sage-grouse | Centrocercus uroph | 211967 | Aves; Neognathae; Gall | GCA_005890655.1 | NCBI | Cmin_1.0 | Scaffold | 14.06.19 | U.S. Geological Survey | 3500535 | 3849570 |
| HLcenUro1 | Centrocercus urophasianus | Greater sage-grouse | Tetrao urophasianu | 9002 | Aves; Neognathae; Gall | GCF_019232065.1 | NCBI | USGS_Curo_1.0 | Scaffold | 15.07.21 | United States Geological Su | 177390 | 34618776 |
| HLcenBen1 | Centropus bengalensis | lesser coucal | | 1463675 | Aves; Neognathae; Neo | GCA_013400815.1 | NCBI | ASM1340081v1 | Scaffold | 10.07.20 | B10K Consortium | 34951 | 1149962 |
| HLcenUni1 | Centropus unirufus | Rufous coucal | | 1118519 | Aves; Neognathae; Neo | GCA_013397695.1 | NCBI | ASM1339769v1 | Scaffold | 10.07.20 | B10K Consortium | 79469 | 2055974 |
| HLcepOrn1 | Cephalopterus ornatus | amazonian umbrellabird | | 114276 | Aves; Neognathae; Neo | GCA_013396775.1 | NCBI | ASM1339677v1 | Scaffold | 10.07.20 | B10K Consortium | 75604 | 292884 |
| HLcepGry1 | Cepphus grylle | Black guillemot | | 28697 | Aves; Neognathae; Neo | GCA_013401065.1 | NCBI | ASM1340106v1 | Scaffold | 10.07.20 | B10K Consortium | 39689 | 16187446 |
| HLcerCor1 | Cercotrichas coryphoeus | Karoo scrub-robin | Erythropygia coryp | 614051 | Aves; Neognathae; Neo | GCA_013398595.1 | NCBI | ASM1339859v1 | Scaffold | 10.07.20 | B10K Consortium | 55393 | 954946 |
| HLcerAme1 | Certhia americana | Brown creeper | | 186443 | Aves; Neognathae; Neo | GCA_018697195.1 | NCBI | ASM1869719v1 | Chromosome | 03.06.21 | Texas Tech University | 143071 | 64356598 |
| HLcerBra1 | Certhia brachydactyla | short-toed tree-creeper | | 73330 | Aves; Neognathae; Neo | GCA_013400355.1 | NCBI | ASM1340035v1 | Scaffold | 10.07.20 | B10K Consortium | 76317 | 865393 |
| HLcerFam1 | Certhia familiaris | Eurasian tree-creeper | | 73333 | Aves; Neognathae; Neo | GCA_013398575.1 | NCBI | ASM1339857v1 | Scaffold | 10.07.20 | B10K Consortium | 48850 | 857734 |
| HLcerFami2A | Certhia familiaris | Eurasian tree-creeper | | 73333 | Aves; Neognathae; Neo | GCA_988280705.1 | NCBI | bCerFam1.hap1.1 | Chromosome | 17.09.26 | WELLCOME SANGER INST | 34856597 | 72781000 |
| HLcetCet1 | Cettia cetti | Cettis warbler | Sylvia cetti | 68486 | Aves; Neognathae; Neo | GCA_013401135.1 | NCBI | ASM1340113v1 | Scaffold | 10.07.20 | B10K Consortium | 62878 | 64977 |
| HLcetCett2A | Cettia cetti | Cettis warbler | Sylvia cetti | 68486 | Aves; Neognathae; Neo | GCA_988281345.1 | NCBI | bCetCet1.hap1.1 | Chromosome | 17.09.26 | WELLCOME SANGER INST | 17750614 | 72805719 |
| HLceuAer1 | Ceuthmochares aereus | Blue malkoha | Cuculus aereus | 1961834 | Aves; Neognathae; Neo | GCA_013398935.1 | NCBI | ASM1339893v1 | Scaffold | 10.07.20 | B10K Consortium | 29269 | 163031 |
| HLchaFre1 | Chaetops frenatus | Rufous rock-jumper | | 221966 | Aves; Neognathae; Neo | GCA_013400775.1 | NCBI | ASM1340077v1 | Scaffold | 10.07.20 | B10K Consortium | 34663 | 250297 |
| HLchaPap1 | Chaetorhynchus papuensis | pygmy drongo | | 254446 | Aves; Neognathae; Neo | GCA_013396525.1 | NCBI | ASM1339652v1 | Scaffold | 10.07.20 | B10K Consortium | 96574 | 712200 |
| HLchaPel1 | Chaetura pelagica | chimney swift | | 8897 | Aves; Neognathae; Neo | GCF_000747805.1 | NCBI | ChaPel_1.0 | Scaffold | 04.09.14 | BGI | 30757 | 3841852 |
| HLchaStan1A | Chalcostigma stanleyi | Blue-mantled thornbill | Trochilus stanleyi | 689208 | Aves; Neognathae; Neo | GCA_054051245.1 | NCBI | bChaSta1.hap1 | Chromosome | 17.12.25 | University of Copenhagen | 1621151 | 72296937 |
| HLchaFas1A | Chamaea fasciata | wrentit | Parus fasciatus | 190680 | Aves; Neognathae; Neo | GCF_029207755.1 | NCBI | bChaFas1.0.hap1 | Scaffold | 14.03.23 | UCLA | 4583527 | 73256386 |
| HLchaFas1B | Chamaea fasciata | wrentit | Parus fasciatus | 190680 | Aves; Neognathae; Neo | GCA_029207785.1 | NCBI | bChaFas1.0.hap2 | Scaffold | 14.03.23 | UCLA | 4583527 | 73097583 |
| HLchaAle1 | Charadrius alexandrinus | Kentish plover | | 50392 | Aves; Neognathae; Neo | GCA_008711295.1 | NCBI | ASM871129v1 | Scaffold | 27.09.19 | Sun Yat-sen University | 129786 | 3290793 |
| HLchaHiat1A | Charadrius hiaticula | Common ringed plover | | 371911 | Aves; Neognathae; Neo | GCA_988281325.1 | NCBI | bChaHia1.hap1.1 | Chromosome | 17.09.26 | WELLCOME SANGER INST | 3234000 | 84010784 |
| chaVoc2 | Charadrius vociferus | killdeer | Oxyechus vociferus | 50402 | Aves; Neognathae; Neo | GCF_000708025.1 | NCBI | ASM70802v2 | Scaffold | 05.08.14 | BGI | 39278 | 3657050 |

### Supplementary Table 8: Bird genomes aligned to the zebra finch T2T assembly.

The reference species is in bold.

| Assembly name | Species | Common name | Other species names | Species Taxonomy ID | Taxonomic Lineage | NCBI accession | Source of assembly | NCBI assembly name | NCBI assembly status | Submission date | Submitter organization | contig N50 (bp) | scaffold N50 (bp) |
|---|---|---|---|---|---|---|---|---|---|---|---|---|---|
| HLchaTor1 | Chauna torquata | southern screamer | | 30388 | Aves; Neognathae; Gall | GCA_013399475.1 | NCBI | ASM1339947v1 | Scaffold | 10.07.20 | B10K Consortium | 39550 | 232486 |
| HLchiMin1 | Chionis minor | black-faced sheathbill | | 227182 | Aves; Neognathae; Neo | GCA_013398295.1 | NCBI | ASM1339829v1 | Scaffold | 10.07.20 | B10K Consortium | 128427 | 592381 |
| HLchiLan1 | Chiroxiphia lanceolata | lance-tailed manakin | | 296741 | Aves; Neognathae; Neo | GCA_009829145.1 | NCBI | bChiLan1.pri | Chromosome | 03.01.20 | Vertebrate Genomes Project | 18496167 | 75608808 |
| HLchlMacq2 | Chlamydotis macqueenii | Macqueens bustard | Chlamydotis macqu | 187382 | Aves; Neognathae; Neo | GCA_036417535.1 | NCBI | bChlMac1.mat | Chromosome | 07.02.24 | Vertebrate Genomes Project | 25335467 | 84623986 |
| HLchlUndUnd1 | Chlamydotis undulata undulata | Houbara bustard | | 187383 | Aves; Neognathae; Neo | GCA_003400225.2 | NCBI | REN_Cundu_1.1 | Scaffold | 15.12.20 | International Fund for Houba | 90121 | 3265787 |
| HLchlHybr1 | Chlidonias hybrida | Whiskered tern | Sterna hybrida,Chli | 297805 | Aves; Neognathae; Neo | GCA_045838335.1 | NCBI | ASM4583833v1 | Scaffold | 09.12.24 | Bird 10,000 Genomes (B10K | 139226 | 12576810 |
| HLchlChlo1A | Chloris chloris | European greenfinch | Carduelis chloris,w | 37601 | Aves; Neognathae; Neo | GCA_987196555.1 | NCBI | bChlChl3.hap1.1 | Chromosome | 03.09.26 | WELLCOME SANGER INST | 78381852 | 78381852 |
| HLchlAen1 | Chloroceryle aenea | American pygmy kingfisher | | 176938 | Aves; Neognathae; Neo | GCA_013399075.1 | NCBI | ASM1339907v1 | Scaffold | 10.07.20 | B10K Consortium | 34835 | 324840 |
| HLchlHar1 | Chloropsis hardwickii | Orange bellied leafbird | Chloropsis hardwic | 667144 | Aves; Neognathae; Neo | GCA_013390065.1 | NCBI | ASM1339006v1 | Scaffold | 06.07.20 | B10K Consortium | 39381 | 572698 |
| HLchoAcu1 | Chordeiles acutipennis | lesser nighthawk | | 118183 | Aves; Neognathae; Neo | GCA_013399635.1 | NCBI | ASM1339963v1 | Scaffold | 10.07.20 | B10K Consortium | 40733 | 630207 |
| HLchrGene1 | Chroicocephalus genei | Slender-billed gull | Larus genei | 1569666 | Aves; Neognathae; Neo | GCA_045788085.1 | NCBI | ASM4578808v1 | Scaffold | 06.12.24 | Bird 10,000 Genomes (B10K | 229057 | 28322704 |
| HLchrMac1 | Chroicocephalus maculipennis | brown-hooded gull | Larus maculipennis | 287016 | Aves; Neognathae; Neo | GCA_013397655.1 | NCBI | ASM1339765v1 | Scaffold | 10.07.20 | B10K Consortium | 39391 | 476221 |
| HLchrRid1 | Chroicocephalus ridibundus | Black-headed gull | Larus ridibundus,La | 1192867 | Aves; Neognathae; Neo | GCA_030820635.1 | NCBI | KIZ_Lrid_1.0 | Chromosome | 18.08.23 | Kunming Institute of Zoology | 18400000 | 83560245 |
| HLchrRidi2 | Chroicocephalus ridibundus | Black-headed gull | Larus ridibundus,La | 1192867 | Aves; Neognathae; Neo | GCF_963924245.1 | NCBI | bChrRid1.1 | Chromosome | 20.01.24 | WELLCOME SANGER INST | 4003687 | 83755488 |
| HLchrAmhe1 | Chrysolophus amherstiae | Lady Amhersts pheasant | Phasianus amherst | 9088 | Aves; Neognathae; Gall | GCA_036784685.1 | NCBI | C_AMH_1 | Scaffold | 23.02.24 | Ashoka University | 3726849 | 3854451 |
| HLchrPic1 | Chrysolophus pictus | golden pheasant | | 9089 | Aves; Neognathae; Gall | GCA_003413605.1 | NCBI | Chrysolophus_pictus_Genor | Scaffold | 20.08.18 | Inner Mongolia Agricultural U | 38217 | 1560063 |
| HLchuBur1 | Chunga burmeisteri | Black-legged seriema | Dicholophus burme | 1352770 | Aves; Neognathae; Neo | GCA_013396505.1 | NCBI | ASM1339650v1 | Scaffold | 10.07.20 | B10K Consortium | 72519 | 1413557 |
| HLcicNig1 | Ciccaba nigrolineata | Black and white owl | | 1118524 | Aves; Neognathae; Neo | GCA_013396715.1 | NCBI | ASM1339671v1 | Scaffold | 10.07.20 | B10K Consortium | 52324 | 419310 |
| HLcicReg1 | Cicinnurus regius | king bird of paradise | | 36263 | Aves; Neognathae; Neo | GCA_003713305.1 | NCBI | CicReg_1.0 | Scaffold | 06.11.18 | University of Vienna | 465502 | 3187586 |
| HLcicBoyc1 | Ciconia boyciana | Oriental stork | Ciconia ciconia boy | 52775 | Aves; Neognathae; Neo | GCF_034638445.1 | NCBI | ASM3463844v1 | Chromosome | 27.12.23 | Northeast Forestry Universit | 35788150 | 102765642 |
| HLcicCico1 | Ciconia ciconia | White stork | Ardea ciconia | 8928 | Aves; Neognathae; Neo | GCA_030584885.1 | NCBI | CIBIO_CCic_1.0 | Scaffold | 31.07.23 | CIBIO - Centro de Investigac | 180212 | 24544117 |
| HLcicCico2A | Ciconia ciconia | White stork | Ardea ciconia | 8928 | Aves; Neognathae; Neo | GCA_987196565.1 | NCBI | bCicCic1.hap1.1 | Chromosome | 08.09.26 | WELLCOME SANGER INST | 44941647 | 87093958 |
| HLcicEpis1A | Ciconia episcopus | Woolly-necked stork | Ardea episcopus | 52776 | Aves; Neognathae; Neo | GCA_988324075.1 | NCBI | bCicEpi1.hap1.1 | Chromosome | 04.10.26 | WELLCOME SANGER INST | 13903473 | 88727062 |
| HLcicMag2 | Ciconia maguari | Maguari stork | Ardea maguari | 52777 | Aves; Neognathae; Neo | GCA_017639555.1 | NCBI | bCicMag1.pri | Chromosome | 30.03.21 | Vertebrate Genomes Project | 23757428 | 85554746 |
| HLcinCin1 | Cinclus cinclus | White-throated dipper | Sturnus cinclus | 127875 | Aves; Neognathae; Neo | GCF_963662255.1 | NCBI | bCinCin1.1 | Chromosome | 11.12.23 | WELLCOME SANGER INST | 3563180 | 74357285 |
| HLcinMex1 | Cinclus mexicanus | American dipper | | 161649 | Aves; Neognathae; Neo | GCA_013399935.1 | NCBI | ASM1339993v1 | Scaffold | 10.07.20 | B10K Consortium | 44268 | 213297 |
| HLcirPec1 | Circaetus pectoralis | black-chested snake-eagle | Circaetus gallicus p | 321084 | Aves; Neognathae; Neo | GCA_013399555.1 | NCBI | ASM1339955v1 | Scaffold | 10.07.20 | B10K Consortium | 28952 | 1302531 |
| HLcirAeru1 | Circus aeruginosus | Western marsh harrier | marsh harrier,Falco | 8964 | Aves; Neognathae; Neo | GCA_045784585.1 | NCBI | ASM4578458v1 | Scaffold | 06.12.24 | Bird 10,000 Genomes (B10K | 197889 | 10156871 |
| HLcirCyan1 | Circus cyaneus | Hen harrier | Falco cyaneus | 43466 | Aves; Neognathae; Neo | GCA_045785005.1 | NCBI | ASM4578500v1 | Scaffold | 06.12.24 | Bird 10,000 Genomes (B10K | 195392 | 7830633 |
| HLcirCyan2A | Circus cyaneus | Hen harrier | Falco cyaneus | 43466 | Aves; Neognathae; Neo | GCA_987196875.1 | NCBI | bCirCya1.hap1.1 | Chromosome | 03.09.26 | WELLCOME SANGER INST | 37854000 | 46491301 |
| HLcisJun1 | Cisticola juncidis | Zitting cisticola | | 52622 | Aves; Neognathae; Neo | GCA_013400215.1 | NCBI | ASM1340021v1 | Scaffold | 10.07.20 | B10K Consortium | 74140 | 873777 |
| HLclaGla1 | Clamator glandarius | Great spotted cuckoo | Cuculus glandarius | 78203 | Aves; Neognathae; Neo | GCA_033459285.1 | NCBI | BPBGC_Cgla_1.0 | Contig | 09.11.23 | Brood Parasitic Bird Genome | 2269972 | 2269972 |
| HLclaHyem1 | Clangula hyemalis | Long-tailed duck | Anas hyemalis | 197941 | Aves; Neognathae; Gall | GCA_963989345.1 | NCBI | bClaHye2.1 | Chromosome | 14.03.24 | WELLCOME SANGER INST | 3738964 | 78069974 |
| HLcliRuf1 | Climacteris rufus | rufous treecreeper | Climacteris rufa | 47695 | Aves; Neognathae; Neo | GCA_013398175.1 | NCBI | ASM1339817v1 | Scaffold | 10.07.20 | B10K Consortium | 72434 | 863000 |
| HLcneLor1 | Cnemophilus loriae | Lorias bird-of-paradise | | 254448 | Aves; Neognathae; Neo | GCA_013397755.1 | NCBI | ASM1339775v1 | Scaffold | 10.07.20 | B10K Consortium | 122939 | 1426893 |
| HLcocCocc1 | Coccothraustes coccothraustes | Hawfinch | Loxia coccothrauste | 37609 | Aves; Neognathae; Neo | GCA_965649865.1 | NCBI | bCocCoc1.h1 | Chromosome | 31.07.25 | ELIXIR Norway | 7278480 | 73935772 |
| HLcocLan1 | Coccyzus lansbergi | Gray capped cuckoo | | 357741 | Aves; Neognathae; Neo | GCA_033558105.1 | NCBI, Harvard | | | 11.05.23 | | 1622296 | 1622296 |
| HLcocCoc1 | Cochlearius cochlearius | boat-billed heron | Cochlearius cochle | 110676 | Aves; Neognathae; Neo | GCA_013396365.1 | NCBI | ASM1339636v1 | Scaffold | 10.07.20 | B10K Consortium | 62809 | 1662124 |
| HLcolAur1 | Colaptes auratus | northern flicker | | 51355 | Aves; Neognathae; Neo | GCA_015227895.1 | NCBI | Caur_TTU_1.0 | Chromosome | 04.11.20 | Texas Tech University | 826960 | 43947546 |
| HLcolVir2 | Colinus virginianus | northern bobwhite | common bobwhite, | 9014 | Aves; Neognathae; Gall | GCA_008692595.1 | NCBI | Cv_LA_1.0 | Scaffold | 07.10.19 | Louisiana State University | 136674 | 66809948 |
| HLcolStr2 | Colius striatus | Speckled mousebird | | 57412 | Aves; Neognathae; Neo | GCF_028858725.1 | NCBI | bColStr4.1.hap1 | Chromosome | 24.02.23 | Vertebrate Genomes Project | 21931325 | 89023854 |
| colStr1 | Colius striatus | speckled mousebird | | 57412 | Aves; Neognathae; Neo | GCF_000690715.1 | NCBI | ASM69071v1 | Scaffold | 13.05.14 | BGI | 25860 | 46063 |
| HLcolMon1 | Coloeus monedula | jackdaw | Coleus monedula,C | 30423 | Aves; Neognathae; Neo | GCA_013407035.1 | NCBI | ASM1340703v1 | Chromosome | 13.07.20 | Univerisity of Munich | 23262489 | 73777161 |
| HLcolMone2A | Coloeus monedula | Jackdaw | Corvus monedula ( | 30423 | Aves; Neognathae; Neo | GCA_965178545.1 | NCBI | bColMon1.hap1.1 | Chromosome | 04.03.25 | WELLCOME SANGER INST | 3289653 | 75391489 |
| HLcolDele1A | Columba delegorguei | Eastern bronze-naped pigeon | | 2953368 | Aves; Neognathae; Neo | GCA_059801895.1 | NCBI | bColDeg1.hap1 | Chromosome | 04.08.26 | Vertebrate Genomes Project | 15561779 | 70374377 |
| HLcolEver1A | Columba eversmanni | Yellow-eyed pigeon | | 2953369 | Aves; Neognathae; Neo | GCA_059801445.1 | NCBI | bColEve1.hap1 | Chromosome | 04.08.26 | Vertebrate Genomes Project | 15313457 | 79067959 |
| HLcolGuin1 | Columba guinea | Speckled pigeon | | 135627 | Aves; Neognathae; Neo | GCA_032206185.1 | NCBI | C.guinea_mat1.0 | Contig | 29.09.23 | University of Utah | 7605730 | 7605730 |
| HLcolJanNit1 | Columba janthina nitens | Japanese wood-pigeon | Janthoenas nitens | 985682 | Aves; Neognathae; Neo | GCA_014362705.1 | NCBI | C_janthina_scaffold_01 | Scaffold | 22.08.20 | Environmental Genomics Of | 109998 | 187831 |
| HLcolLiv2 | Columba livia | rock pigeon | carrier pigeon,rock | 8932 | Aves; Neognathae; Neo | GCA_000337935.2 | NCBI | Cliv_2.1 | Scaffold | 13.12.17 | BGI | 26627 | 14233134 |
| HLcolLivi3 | Columba livia | Rock pigeon | carrier pigeon,dome | 8932 | Aves; Neognathae; Neo | GCF_036013475.1 | NCBI | bColLiv1.pat.W.v2 | Chromosome | 08.04.24 | Vertebrate Genomes Project | 14042120 | 68980706 |
| HLcolLiviGym4A | Columba livia gymnocycla | Rock pigeon | Columba livia dome | 3698144 | Aves; Neognathae; Neo | GCA_059932565.1 | NCBI | bColLiv6.hap1 | Chromosome | 07.08.26 | Vertebrate Genomes Project | 20983659 | 79387282 |
| HLcolOena1A | Columba oenas | Stock dove | | 160229 | Aves; Neognathae; Neo | GCA_987196055.1 | NCBI | bColOen2.hap1.1 | Chromosome | 08.09.26 | WELLCOME SANGER INST | 61555839 | 69828469 |
| HLcolPalu1 | Columba palumbus | common wood pigeon | | 8934 | Aves; Neognathae; Neo | GCA_965250375.1 | NCBI | bColPal1.1 | Chromosome | 20.04.25 | WELLCOME SANGER INST | 3440717 | 72549161 |
| HLcolPic1 | Columbina picui | picui ground-dove | | 115618 | Aves; Neognathae; Neo | GCA_013397635.1 | NCBI | ASM1339763v1 | Scaffold | 10.07.20 | B10K Consortium | 24994 | 616882 |
| HLcopSec1 | Copsychus sechellarum | Seychelles magpie robin | | 797021 | Aves; Neognathae; Neo | GCA_013398635.1 | NCBI | ASM1339863v1 | Scaffold | 10.07.20 | B10K Consortium | 109076 | 11085488 |
| HLcopSech2A | Copsychus sechellarum | Seychelles magpie-robin | | 797021 | Aves; Neognathae; Neo | GCA_054084125.1 | NCBI | bCopSec1.hap1 | Chromosome | 18.12.25 | Vertebrate Genomes Project | 13305154 | 68559407 |
| HLcorCaud1 | Coracias caudatus | Lilac-breasted roller | Coracias caudata | 56292 | Aves; Neognathae; Neo | GCA_977969605.1 | NCBI | B10K-USNM-621688 | Scaffold | 04.02.26 | B10K project | 147870 | 3298234 |
| HLcorCyan1 | Coracias cyanogaster | Blue-bellied roller | | 1547490 | Aves; Neognathae; Neo | GCA_033124195.1 | NCBI | ASM3312419v1 | Scaffold | 30.10.23 | Iridian Genomes | 21473 | 58543 |
| HLcorGarr1 | Coracias garrulus | European roller | Blauracke | 188338 | Aves; Neognathae; Neo | GCA_045787065.1 | NCBI | ASM4578706v1 | Scaffold | 06.12.24 | Bird 10,000 Genomes (B10K | 190116 | 10306263 |

### Supplementary Table 8: Bird genomes aligned to the zebra finch T2T assembly.

The reference species is in bold.

| Assembly name | Species | Common name | Other species names | Species Taxonomy ID | Taxonomic Lineage | NCBI accession | Source of assembly | NCBI assembly name | NCBI assembly status | Submission date | Submitter organization | contig N50 (bp) | scaffold N50 (bp) |
|---|---|---|---|---|---|---|---|---|---|---|---|---|---|
| HLcorAtra2 | Coragyps atratus | Black vulture | Vultur atratus | 33614 | Aves; Neognathae; Neo | GCA_055772195.1 | NCBI | ASM5577219v1 | Scaffold | 10.03.26 | Bird 10,000 Genomes (B10K | 46691 | 363760 |
| HLcorAlt1 | Corapipo altera | White-ruffed manakin | | 415028 | Aves; Neognathae; Neo | GCA_003945725.1 | NCBI | ASM394572v1 | Scaffold | 14.12.18 | Smithsonian Institution | 262501 | 12385833 |
| corBra1 | Corvus brachyrhynchos | American crow | | 85066 | Aves; Neognathae; Neo | GCF_000691975.1 | NCBI | ASM69197v1 | Scaffold | 02.06.14 | BGI | 29093 | 6953989 |
| HLcorCora1A | Corvus corax | Common raven | Kolkrabe | 56781 | Aves; Neognathae; Neo | GCA_987196915.1 | NCBI | bCorCor1.hap1.1 | Chromosome | 08.09.26 | WELLCOME SANGER INST | 29958128 | 77093094 |
| HLcorCor2 | Corvus cornix cornix | hooded crow | hoodiecrow,Nebelk | 932674 | Aves; Neognathae; Neo | GCA_002023255.2 | NCBI | ASM202325v2 | Scaffold | 25.04.17 | Uppsala University, Evolution | 8911460 | 18368925 |
| HLcorCor3 | Corvus cornix cornix | hooded crow | hoodiecrow,Nebelk | 932674 | Aves; Neognathae; Neo | GCA_000738735.2 | NCBI | ASM73873v2 | Scaffold | 08.03.17 | Uppsala University | 97330 | 21080102 |
| HLcorCorCor4 | Corvus cornix cornix | hooded crow | Nebelkraehe,hoodi | 932674 | Aves; Neognathae; Neo | GCA_000738735.4 | NCBI | ASM73873v4 | Chromosome | 01.04.20 | Uppsala University | 7830412 | 74117537 |
| HLcorCoro1A | Corvus corone | Carrion crow | Rabenkraehe | 30422 | Aves; Neognathae; Neo | GCA_987196955.1 | NCBI | bCorCoo1.hap1.1 | Chromosome | 08.09.26 | WELLCOME SANGER INST | 33170000 | 66947039 |
| HLcorFrug1A | Corvus frugilegus | Rook | | 75140 | Aves; Neognathae; Neo | GCA_987196625.1 | NCBI | bCorFru1.hap1.1 | Chromosome | 08.09.26 | WELLCOME SANGER INST | 32811667 | 76331610 |
| HLcorHaw3 | Corvus hawaiiensis | hawaiian crow | | 134902 | Aves; Neognathae; Neo | GCF_020740725.1 | NCBI | bCorHaw1.pri.cur | Chromosome | 04.11.21 | Vertebrate Genomes Project | 23064755 | 76278832 |
| HLcorKub1 | Corvus kubaryi | Mariana crow | | 68294 | Aves; Neognathae; Neo | GCF_017639235.1 | NCBI | C.kubaryi_AGA036_p1.0 | Scaffold | 30.03.21 | United States Geological Su | 211131 | 17891236 |
| HLcorMac1 | Corvus macrorhynchos | Large-billed crow | jungle crow,Corvus | 36249 | Aves; Neognathae; Neo | GCA_014363025.1 | NCBI | C_macrorhynchos_scaffold_ | Scaffold | 22.08.20 | Environmental Genomics Of | 52265 | 133802 |
| HLcorMon1 | Corvus moneduloides | New Caledonian crow | | 1196302 | Aves; Neognathae; Neo | GCA_009650955.1 | NCBI | bCorMon1.pri | Chromosome | 14.11.19 | Vertebrate Genomes Project | 11524098 | 74699841 |
| HLcorCris1 | Corythaeola cristata | Great blue turaco | Musophaga cristata | 103954 | Aves; Neognathae; Neo | GCA_013396815.1 | NCBI | ASM1339681v1 | Scaffold | 10.07.20 | B10K Consortium | 7216 | 102987 |
| HLcorCon1 | Corythaixoides concolor | grey go-away-bird | | 103956 | Aves; Neognathae; Neo | GCA_013399495.1 | NCBI | ASM1339949v1 | Scaffold | 10.07.20 | B10K Consortium | 52683 | 1108645 |
| HLcosNive1 | Cossypha niveicapilla | Snowy-crowned robin-chat | Turdus niveicapilla | 228316 | Aves; Neognathae; Neo | GCA_027576815.1 | NCBI | ASM2757681v1 | Scaffold | 06.01.23 | Iridian Genomes | 9328 | 58307819 |
| HLcotCotu1 | Coturnix coturnix | Common quail | Tetrao coturnix | 9091 | Aves; Neognathae; Gall | GCA_051820755.1 | NCBI | ASM5182075v1 | Chromosome | 05.08.25 | Donana Biological Station (E | 2547645 | 75266076 |
| cotJap2 | Coturnix japonica | Japanese quail | Coturnix coturnix ja | 93934 | Aves; Neognathae; Gall | GCF_001577835.1 | NCBI | Coturnix japonica 2.0 | Chromosome | 01.03.16 | McDonnell Genome Institute | 511217 | 2975000 |
| HLcotJapo3 | Coturnix japonica | Japanese quail | Coturnix coturnix ja | 93934 | Aves; Neognathae; Gall | GCF_054131305.1 | NCBI | WE-NBRP24 | Chromosome | 23.12.25 | NBRP Chickens & Quails | 20383166 | 56593093 |
| HLcreCrex1A | Crex crex | Corn crake | Rallus crex,grass q | 185586 | Aves; Neognathae; Neo | GCA_987197635.1 | NCBI | bCreCre1.hap1.1 | Chromosome | 02.09.26 | WELLCOME SANGER INST | 58472755 | 84903121 |
| HLcroCros1 | Crossoptilon crossoptilon | White-eared pheasant | Phasianus crossop | 30408 | Aves; Neognathae; Gall | GCA_036346035.1 | NCBI | ASM3634603v1 | Scaffold | 02.02.24 | The University of North Caro | 29586366 | 29586366 |
| HLcroMan1 | Crossoptilon mantchuricum | brown eared-pheasant | | 9097 | Aves; Neognathae; Gall | GCA_019593555.1 | NCBI | cma1 | Scaffold | 13.08.21 | Beijing Normal University | 157489 | 3632751 |
| HLcroSul1 | Crotophaga sulcirostris | groove-billed ani | | 33598 | Aves; Neognathae; Neo | GCA_013397455.1 | NCBI | ASM1339745v1 | Scaffold | 10.07.20 | B10K Consortium | 83601 | 1692907 |
| HLcryCin1 | Crypturellus cinnamomeus | Thicket tinamou | | 889801 | Aves; Palaeognathae; T | GCA_003342915.1 | NCBI | cryCin1 | Scaffold | 26.07.18 | Harvard University | 60620 | 2401919 |
| HLcrySou1 | Crypturellus soui | Little tinamou | | 458187 | Aves; Palaeognathae; T | GCA_013389845.1 | NCBI | ASM1338984v1 | Scaffold | 06.07.20 | B10K Consortium | 79009 | 846765 |
| HLcryUnd1 | Crypturellus undulatus | Undulated tinamou | | 48396 | Aves; Palaeognathae; T | GCA_013389825.1 | NCBI | ASM1338982v1 | Scaffold | 06.07.20 | B10K Consortium | 99502 | 387774 |
| HLcucCan2 | Cuculus canorus | common cuckoo | | 55661 | Aves; Neognathae; Neo | GCA_017976375.1 | NCBI | bCucCan1.pri | Chromosome | 15.04.21 | Vertebrate Genomes Project | 20797936 | 78325852 |
| HLcurCant1 | Curruca cantillans | Eastern subalpine warbler | subalpine warbler,M | 208071 | Aves; Neognathae; Neo | GCA_045784985.1 | NCBI | ASM4578498v1 | Scaffold | 06.12.24 | Bird 10,000 Genomes (B10K | 180709 | 10874106 |
| HLcurComm1A | Curruca communis | Greater whitethroat | Common whitethro | 216193 | Aves; Neognathae; Neo | GCA_987195945.1 | NCBI | bSylCom1.hap1.1 | Chromosome | 03.09.26 | WELLCOME SANGER INST | 65048108 | 72723166 |
| HLcurRupp1 | Curruca ruppeli | Rueppells warbler | Sylvia rueppelli,Syl | 216219 | Aves; Neognathae; Neo | GCA_045787085.1 | NCBI | ASM4578708v1 | Scaffold | 06.12.24 | Bird 10,000 Genomes (B10K | 161249 | 18940552 |
| HLcyaCae1 | Cyanistes caeruleus | blue tit | Parus caeruleus,Bl | 156563 | Aves; Neognathae; Neo | GCA_002901205.1 | NCBI | cyaCae2 | Scaffold | 26.01.18 | Dr. Bernd Tmmermann, NGS | 105778 | 16846143 |
| HLcyaCaer2A | Cyanistes caeruleus | Blue tit | Blaumeise,Parus ca | 156563 | Aves; Neognathae; Neo | GCF_971803275.1 | NCBI | bCyaCae1.hap1.1 | Chromosome | 13.09.25 | WELLCOME SANGER INST | 3559555 | 82237909 |
| HLcyaCris1A | Cyanocitta cristata | Blue jay | Corvus cristatus | 28727 | Aves; Neognathae; Neo | GCA_046129655.1 | NCBI | bCyaCrs1.hap1 | Chromosome | 18.12.24 | Vertebrate Genomes Project | 6932545 | 76484566 |
| HLcyaStel1 | Cyanocitta stelleri | Stellers jay | Corvus stelleri | 114083 | Aves; Neognathae; Neo | GCA_026167965.1 | NCBI | bCyaSte1.0.p | Scaffold | 14.11.22 | UCLA | 7854909 | 25842608 |
| HLcyaYuca1 | Cyanocorax yucatanicus | Yucatan jay | Cyanocitta yucatan | 402026 | Aves; Neognathae; Neo | GCA_048174265.1 | NCBI | C.yucatanicus_CY_8788_pri | Contig | 27.02.25 | Harvard University | 13535775 | 13535775 |
| HLcyaRuf1 | Cyanoderma ruficeps | rufous-capped babbler | Stachyridopsis rufic | 181631 | Aves; Neognathae; Neo | GCA_008694505.1 | NCBI | ASM869450v1 | Scaffold | 25.09.19 | Academia Sinica | 194313 | 15643638 |
| HLcyaPata1 | Cyanoliseus patagonus | Burrowing parakeet | Psittacus patagonu | 309862 | Aves; Neognathae; Neo | GCA_025629865.1 | NCBI | ASM2562986v1 | Scaffold | 08.10.22 | Iridian Genomes | 11117 | 23079 |
| HLcygAtr1 | Cygnus atratus | black swan | | 8868 | Aves; Neognathae; Gall | GCA_013377495.1 | NCBI | Cygnus_atratus_primary_v1 | Contig | 30.06.20 | The University of Queenslan | 12814145 | 12814145 |
| HLcygAtr2 | Cygnus atratus | Black swan | Anas atrata | 8868 | Aves; Neognathae; Gall | GCF_013377495.2 | NCBI | CAtr_DNAZoo_HiC_assemb | Chromosome | 03.08.22 | The University of Queenslan | 28995010 | 84552148 |
| HLcygBuc1 | Cygnus buccinator | trumperter swan | | 48397 | Aves; Neognathae; Gall | GCA_019232035.1 | NCBI | ASM1923203v1 | Scaffold | 15.07.21 | United States Geological Su | 156610 | 38071269 |
| HLcygColu1 | Cygnus columbianus | Tundra swan | Anas columbianus, | 110926 | Aves; Neognathae; Gall | GCA_965151615.1 | NCBI | bCygCol1.1 | Chromosome | 15.02.25 | WELLCOME SANGER INST | 3838603 | 78162771 |
| HLcygCygn1A | Cygnus cygnus | Common whooper | Anas cygnus | 219595 | Aves; Neognathae; Gall | GCA_965278775.1 | NCBI | bCygCyg1.hap1.1 | Chromosome | 10.05.25 | WELLCOME SANGER INST | 2482267 | 65831537 |
| HLcygOlo1 | Cygnus olor | mute swan | | 8869 | Aves; Neognathae; Gall | GCA_009769625.1 | NCBI | bCygOlo1.pri | Chromosome | 23.12.19 | Vertebrate Genomes Project | 7743145 | 81035313 |
| HLcyrMon1 | Cyrtonyx montezumae | Montezuma quail | Ortyx montezumae | 9017 | Aves; Neognathae; Gall | GCF_038088225.1 | NCBI | pur_monq_1.0 | Scaffold | 12.04.24 | Purdue University | 8147501 | 36229164 |
| HLdapChr1 | Daphoenositta chrysoptera | varied sittella | | 254528 | Aves; Neognathae; Neo | GCA_013397915.1 | NCBI | ASM1339791v1 | Scaffold | 10.07.20 | B10K Consortium | 79485 | 804295 |
| HLdasBro1 | Dasyornis broadbenti | rufous bristle-bird | | 243059 | Aves; Neognathae; Neo | GCA_013397935.1 | NCBI | ASM1339793v1 | Scaffold | 10.07.20 | B10K Consortium | 67799 | 1415013 |
| HLdelDasy1 | Delichon dasypus | Asian house martin | Chelidon dasypus | 317145 | Aves; Neognathae; Neo | GCA_037837765.1 | NCBI | ASM3783776v1 | Scaffold | 29.03.24 | Academia Sinica | 20730791 | 74747089 |
| HLdelUrbi2A | Delichon urbicum | Northern house-martin | Hirundo urbica,Deli | 88116 | Aves; Neognathae; Neo | GCA_988324195.1 | NCBI | bDelUrb1.hap1.1 | Chromosome | 04.10.26 | WELLCOME SANGER INST | 38016527 | 70900035 |
| HLdenFuli1 | Dendrocincla fuliginosa | Plain-brown woodcreeper | Dendrocopus fuligin | 183179 | Aves; Neognathae; Neo | GCA_035047845.1 | NCBI | ASM3504784v1 | Scaffold | 03.01.24 | Iridian Genomes | 37189 | 70894503 |
| HLdenMajo1A | Dendrocopos major | Great rufous woodcreeper | great spotted wood | 183177 | Aves; Neognathae; Neo | GCA_987197325.1 | NCBI | bXipMaj1.hap1.1 | Chromosome | 08.09.26 | WELLCOME SANGER INST | 15329216 | 36757218 |
| HLdenArbo1 | Dendrocygna arborea | Black-billed whistling-duck | Anas arborea,West | 8871 | Aves; Neognathae; Gall | GCA_049176575.1 | NCBI | ASM4917657v1 | Scaffold | 29.03.25 | Iridian Genomes | 42527 | 77598070 |
| HLdenAutu1 | Dendrocygna autumnalis | Black-bellied whistling-duck | red-billed whistling- | 8873 | Aves; Neognathae; Gall | GCA_048604525.1 | NCBI | ASM4860452v1 | Scaffold | 18.03.25 | Iridian Genomes | 31645 | 66240164 |
| HLdenBico1 | Dendrocygna bicolor | Fulvous whistling-duck | fulvous tree duck,A | 8874 | Aves; Neognathae; Gall | GCA_051419595.1 | NCBI | ASM5141959v1 | Scaffold | 20.07.25 | Iridian Genomes | 22455 | 77754676 |
| HLdenVidu1 | Dendrocygna viduata | White-faced whistling-duck | white-faced tree du | 8876 | Aves; Neognathae; Gall | GCA_051419395.1 | NCBI | ASM5141939v1 | Scaffold | 20.07.25 | Iridian Genomes | 13425 | 77497130 |
| HLdicExi1 | Dicaeum eximium | Red-banded flowerpecker | | 667154 | Aves; Neognathae; Neo | GCA_013396995.1 | NCBI | ASM1339699v1 | Scaffold | 10.07.20 | B10K Consortium | 117005 | 1096110 |
| HLdicMeg1 | Dicrurus megarhynchus | Paradise drongo | | 450177 | Aves; Neognathae; Neo | GCA_013399195.1 | NCBI | ASM1339919v1 | Scaffold | 10.07.20 | B10K Consortium | 143784 | 1068420 |
| HLdigBru1 | Diglossa brunneiventris | black-throated flowerpiercer | | 547948 | Aves; Neognathae; Neo | GCA_019023105.1 | NCBI | LSU_DiBr_2.0 | Chromosome | 24.06.21 | Louisiana State University | 7273401 | 67281049 |
| HLdioNobi1 | Diopsittaca nobilis | Red-shouldered macaw | Psittacus nobilis,Ar | 178888 | Aves; Neognathae; Neo | GCA_024337085.1 | NCBI | ASM2433708v1 | Scaffold | 20.07.22 | Iridian Genomes | 20970 | 31393 |
| HLdipMag1 | Diphyllodes magnificus | Magnificent bird of paradise | Cicinnurus magnific | 28716 | Aves; Neognathae; Neo | GCA_003713285.1 | NCBI | DipMag_1.0 | Scaffold | 06.11.18 | University of Vienna | 241639 | 6488714 |

### Supplementary Table 8: Bird genomes aligned to the zebra finch T2T assembly.

The reference species is in bold.

| Assembly name | Species | Common name | Other species names | Species Taxonomy ID | Taxonomic Lineage | NCBI accession | Source of assembly | NCBI assembly name | NCBI assembly status | Submission date | Submitter organization | contig N50 (bp) | scaffold N50 (bp) |
|---|---|---|---|---|---|---|---|---|---|---|---|---|---|
| HLdonAtr1 | Donacobius atricapilla | Black capped donacobius | Donacobius atricap | 237420 | Aves; Neognathae; Neo | GCA_013397315.1 | NCBI | ASM1339731v1 | Scaffold | 10.07.20 | B10K Consortium | 64871 | 542855 |
| HLdroNov3 | Dromaius novaehollandiae | Emu | Casuarius novaeho | 8790 | Aves; Palaeognathae; C | GCF_036370855.1 | NCBI | bDroNov1.hap1 | Chromosome | 26.02.24 | Vertebrate Genomes Project | 24239989 | 77929039 |
| HLdroArd1 | Dromas ardeola | Crab plover | | 458190 | Aves; Neognathae; Neo | GCA_013398915.1 | NCBI | ASM1339891v1 | Scaffold | 10.07.20 | B10K Consortium | 40991 | 314166 |
| HLdroPav1 | Dromococcyx pavoninus | Pavonine cuckoo | | 3054325 | Aves; Neognathae; Neo | GCA_033558185.1 | NCBI, Harvard | | | 11.05.23 | | 1835311 | 1835311 |
| HLdroPavo1 | Dromococcyx pavoninus | Pavonine cuckoo | | 3054325 | Aves; Neognathae; Neo | GCA_033558185.1 | NCBI | BPBGC_Dpav_1.0 | Contig | 13.11.23 | Brood Parasitic Bird Genome | 1835311 | 1835311 |
| HLdryBru1 | Drymodes brunneopygia | Southern scrub robin | | 626378 | Aves; Neognathae; Neo | GCA_013400955.1 | NCBI | ASM1340095v1 | Scaffold | 10.07.20 | B10K Consortium | 79910 | 443364 |
| HLpicPub3 | Dryobates pubescens | Downy woodpecker | Picoides pubescen | 118200 | Aves; Neognathae; Neo | GCF_014839835.1 | NCBI | bDryPub1.pri | Chromosome | 02.10.20 | Vertebrate Genomes Project | 19150283 | 38715865 |
| HLdryMart1 | Dryocopus martius | Black woodpecker | Picus martius | 187859 | Aves; Neognathae; Neo | GCA_045788425.1 | NCBI | ASM4578842v1 | Scaffold | 06.12.24 | Bird 10,000 Genomes (B10K | 171933 | 6562138 |
| HLdumCaro1A | Dumetella carolinensis | Grey catbird | Dumatella caroliner | 111981 | Aves; Neognathae; Neo | GCA_057427935.1 | NCBI | bDumCar1.hap1 | Chromosome | 11.05.26 | Vertebrate Genomes Project | 22443345 | 68734231 |
| HLdyaCas1 | Dyaphorophyia castanea | Chestnut wattle eye | Platysteira castane | 1160851 | Aves; Neognathae; Neo | GCA_013397175.1 | NCBI | ASM1339717v1 | Scaffold | 10.07.20 | B10K Consortium | 84600 | 719154 |
| HLeclRor1 | Eclectus roratus | Eclectus parrot | Electus roratus,Lor | 176024 | Aves; Neognathae; Neo | GCA_011763535.1 | NCBI | ASM1176353v1 | Scaffold | 27.03.20 | IRIDIAN GENOMES | 86912 | 3064750 |
| HLedoCoe1 | Edolisoma coerulescens | Black faced cuckooshrike | Ceblepyris coerules | 2585810 | Aves; Neognathae; Neo | GCA_013397115.1 | NCBI | ASM1339711v1 | Scaffold | 10.07.20 | B10K Consortium | 131175 | 1336768 |
| HLegrEulo1 | Egretta eulophotes | Chinese egret | Herodias eulophote | 458089 | Aves; Neognathae; Neo | GCA_056459225.1 | NCBI | EgrEul1.0 | Chromosome | 31.03.26 | Xiamen University | 84397422 | 84397422 |
| egrGar1 | Egretta garzetta | little egret | | 188379 | Aves; Neognathae; Neo | GCF_000687185.1 | NCBI | ASM68718v1 | Scaffold | 09.05.14 | College of Medicine and For | 29019 | 3067157 |
| HLelaAxil1 | Elanus axillaris | Black-shouldered kite | Falco axillaris | 387829 | Aves; Neognathae; Neo | GCA_026212715.1 | NCBI | ASM2621271v1 | Scaffold | 16.11.22 | Iridian Genomes | 30028 | 35952584 |
| HLelaCaer1 | Elanus caeruleus | Black-winged kite | Falco caeruleus | 387830 | Aves; Neognathae; Neo | GCA_982554285.1 | NCBI | B10K-D-MNHN-56 | Scaffold | 03.05.26 | Center for Evolutionary Holo | 87233 | 158423 |
| HLelmNigr1 | Elminia nigromitrata | Dusky crested-flycatcher | Trochocercus nigro | 107234 | Aves; Neognathae; Neo | GCA_041045045.1 | NCBI | ASM4104504v1 | Scaffold | 05.08.24 | Iridian Genomes | 32485 | 71327542 |
| HLembCala1 | Emberiza calandra | Corn bunting | Miliaria calandra,Gr | 460200 | Aves; Neognathae; Neo | GCA_045783115.1 | NCBI | ASM4578311v1 | Scaffold | 06.12.24 | Bird 10,000 Genomes (B10K | 142367 | 6035664 |
| HLembCala2A | Emberiza calandra | Corn bunting | Miliaria calandra,Gr | 460200 | Aves; Neognathae; Neo | GCA_988240425.1 | NCBI | bEmbCal1.hap1.1 | Chromosome | 10.09.26 | WELLCOME SANGER INST | 10100845 | 42034963 |
| HLembCitr1A | Emberiza citrinella | Yellowhammer | Goldammer | 37595 | Aves; Neognathae; Neo | GCA_987217005.1 | NCBI | bEmbCit1.hap1.1 | Chromosome | 08.09.26 | WELLCOME SANGER INST | 16642000 | 65349103 |
| HLembEle1 | Emberiza elegans | yellow-throated bunting | Schoeniclus elegar | 160761 | Aves; Neognathae; Neo | GCA_022818055.1 | NCBI | ASM2281805v1 | Scaffold | 05.04.22 | Institute of Zoology, Chinese | 3607765 | 73992973 |
| HLembFuc1 | Emberiza fucata | Chestnut eared bunting | | 337179 | Aves; Neognathae; Neo | GCA_013398835.1 | NCBI | ASM1339883v1 | Scaffold | 10.07.20 | B10K Consortium | 19687 | 892245 |
| HLembRuti1 | Emberiza rutila | Chestnut bunting | | 267979 | Aves; Neognathae; Neo | GCA_051527255.1 | NCBI | ASM5152725v1 | Scaffold | 24.07.25 | Anhui University | 133945 | 11172215 |
| HLembSchoSch1 | Emberiza schoeniclus schoeni | Reed bunting | Schoeniclus schoe | 505311 | Aves; Neognathae; Neo | GCA_982553565.1 | NCBI | B10K-D-NMHD-110 | Scaffold | 30.04.26 | Center for Evolutionary Holo | 117583 | 9105897 |
| HLembSpod1 | Emberiza spodocephala | Black-faced bunting | 1776,Schoeniclus s | 125294 | Aves; Neognathae; Neo | GCA_055697235.1 | NCBI | ASM5569723v1 | Chromosome | 04.03.26 | Anhui University | 10073190 | 64073110 |
| HLembTaha1 | Emberiza tahapisi | Cinnamon-breated bunting | | 504327 | Aves; Neognathae; Neo | GCA_058130095.1 | NCBI | bFriTah1.1.rep | Chromosome | 09.06.26 | University of Copenhagen | 4594849 | 64191539 |
| HLembTris1 | Emberiza tristrami | Tristrams bunting | | 267980 | Aves; Neognathae; Neo | GCA_056459205.1 | NCBI | ASM5645920v1 | Chromosome | 31.03.26 | Anhui University | 22423279 | 64940829 |
| HLempAln1 | Empidonax alnorum | alder flycatcher | | 209618 | Aves; Neognathae; Neo | GCA_023644505.1 | NCBI | EAln_1.0 | Scaffold | 02.06.22 | University of Toronto Scarbo | 165784 | 7733337 |
| HLempTra1 | Empidonax traillii | willow flycatcher | | 164674 | Aves; Neognathae; Neo | GCA_003031625.1 | NCBI | ASM303162v1 | Scaffold | 03.04.18 | UCLA | 86564 | 895074 |
| HLentCya1 | Entomyzon cyanotis | Blue faced honeyeater | Gracula cyanotis | 266349 | Aves; Neognathae; Neo | GCA_020137895.1 | NCBI | ASM2013789v1 | Scaffold | 24.09.21 | Harvard University | 202860 | 4504408 |
| HLentCya2 | Entomyzon cyanotis | Blue faced honeyeater | Gracula cyanotis | 266349 | Aves; Neognathae; Neo | GCA_024500445.1 | NCBI | MCZ_Ecyan_1.0 | Contig | 01.08.22 | Harvard University | 27441776 | 27441776 |
| HLeolRos1 | Eolophus roseicapillus | galah | Eolophus roseicapi | 176039 | Aves; Neognathae; Neo | GCA_013397615.1 | NCBI | ASM1339761v1 | Scaffold | 10.07.20 | B10K Consortium | 21735 | 418393 |
| HLeopAus1 | Eopsaltria australis | eastern yellow robin | Motacilla australis | 44318 | Aves; Neognathae; Neo | GCA_003426825.1 | NCBI | eyr_v1 | Scaffold | 23.08.18 | Deakin University | 641411 | 987278 |
| HLeopAus2 | Eopsaltria australis | eastern yellow robin | Motacilla australis | 44318 | Aves; Neognathae; Neo | DNA Zoo Consortium | DNA Zoo Consortium | | | 01.11.21 | | 1482134 | 111210322 |
| HLereAlp1 | Eremophila alpestris peregrina | horned lark | Chionophila alpestr | 2668079 | Aves; Neognathae; Neo | GCA_009792885.1 | NCBI | CLO_EAlp_1.0 | Scaffold | 23.12.19 | Cornell University | 193817 | 9421811 |
| HLeriRub1 | Erithacus rubecula | European robin | robin | 37610 | Aves; Neognathae; Neo | GCA_903797595.1 | NCBI | bEriRub2.1 | Chromosome | 27.06.20 | SC | 5585877 | 46560559 |
| HLerpZan1 | Erpornis zantholeuca | White bellied erpornis | | 1112836 | Aves; Neognathae; Neo | GCA_013400515.1 | NCBI | ASM1340051v1 | Scaffold | 10.07.20 | B10K Consortium | 45331 | 176063 |
| HLeryMcc1 | Erythrocercus mccallii | Chestnut capped flycatcher | | 107208 | Aves; Neognathae; Neo | GCA_013397435.1 | NCBI | ASM1339743v1 | Scaffold | 10.07.20 | B10K Consortium | 83996 | 346475 |
| HLeryGou1 | Erythrura gouldiae | Gouldian finch | Chloebia gouldiae g | 44316 | Aves; Neognathae; Neo | GCA_003676055.1 | NCBI | GouldianFinch | Scaffold | 23.10.18 | CIBIO/InBIO Research Cent | 137954 | 17126938 |
| HLeubBou1 | Eubucco bourcierii | red-headed barbet | | 91767 | Aves; Neognathae; Neo | GCA_013396675.1 | NCBI | ASM1339667v1 | Scaffold | 10.07.20 | B10K Consortium | 26549 | 208022 |
| HLeudRube1 | Eudocimus ruber | Scarlet ibis | Scolopax rubra | 335483 | Aves; Neognathae; Neo | GCA_041043685.1 | NCBI | ASM4104368v1 | Scaffold | 05.08.24 | Iridian Genomes | 35096 | 101016769 |
| HLeudRube2A | Eudocimus ruber | Scarlet ibis | Scolopax rubra | 335483 | Aves; Neognathae; Neo | GCA_988323725.1 | NCBI | bEudRub1.hap1.1 | Chromosome | 03.10.26 | WELLCOME SANGER INST | 2931706 | 101376009 |
| HLeudEle1 | Eudromia elegans | elegant crested-tinamou | | 8805 | Aves; Palaeognathae; T | GCA_003342815.1 | NCBI | eudEle1 | Scaffold | 26.07.18 | Harvard University | 126242 | 3261870 |
| HLeudEleg2A | Eudromia elegans | Elegant crested-tinamou | | 8805 | Aves; Palaeognathae; T | GCA_047922985.1 | NCBI | bEudEle1_v1.hap1 | Chromosome | 20.02.25 | University of Copenhagen | 11629215 | 66803183 |
| HLeudChr1 | Eudyptes chrysocome | Rockhopper penguin | Eudyptes crestatus | 79626 | Aves; Neognathae; Neo | GCA_010085355.1 | NCBI | BGI_Echrysoc.V1 | Scaffold | 31.01.20 | BGI-Shenzhen | 80552 | 1949323 |
| HLeudChy1 | Eudyptes chrysolophus | Macaroni penguin | Eudyptes chrysolop | 79627 | Aves; Neognathae; Neo | GCA_010084205.1 | NCBI | BGI_Echrysol.V1 | Scaffold | 31.01.20 | BGI-Shenzhen | 215030 | 13794837 |
| HLeudFil1 | Eudyptes filholi | Southern rockhopper penguin | Eudyptes cristatus | 1419345 | Aves; Neognathae; Neo | GCA_010085365.1 | NCBI | BGI_Echrysoc_fil.V1 | Scaffold | 31.01.20 | BGI-Shenzhen | 86112 | 6429221 |
| HLeudMos1 | Eudyptes moseleyi | Northern rockhopper penguin | | 2495534 | Aves; Neognathae; Neo | GCA_010082375.1 | NCBI | BGI_Emos.V1 | Scaffold | 31.01.20 | BGI-Shenzhen | 42318 | 2252023 |
| HLeudPac1 | Eudyptes pachyrhynchus | Fiordland penguin | | 37080 | Aves; Neognathae; Neo | GCA_010085335.1 | NCBI | BGI_Epac.V1 | Scaffold | 31.01.20 | BGI-Shenzhen | 58247 | 8912950 |
| HLeudRob1 | Eudyptes robustus | Snares penguin | | 345251 | Aves; Neognathae; Neo | GCA_010085315.1 | NCBI | BGI_Erob.V1 | Scaffold | 31.01.20 | BGI-Shenzhen | 83286 | 367542 |
| HLeudSch1 | Eudyptes schlegeli | Royal penguin | Eudyptes chrysolop | 57240 | Aves; Neognathae; Neo | GCA_010080425.1 | NCBI | BGI_Esch.V1 | Scaffold | 31.01.20 | BGI-Shenzhen | 42596 | 1894246 |
| HLeudScl1 | Eudyptes sclateri | Erect-crested penguin | | 92688 | Aves; Neognathae; Neo | GCA_010078445.1 | NCBI | BGI_Escl.V1 | Scaffold | 31.01.20 | BGI-Shenzhen | 83178 | 1921244 |
| HLeudAlb1 | Eudyptula albosignata | White-flippered penguin | Eudyptula minor alb | 345258 | Aves; Neognathae; Neo | GCA_010080465.1 | NCBI | BGI_Emin_alb.V1 | Scaffold | 31.01.20 | BGI-Shenzhen | 104210 | 21866543 |
| HLeudMin1 | Eudyptula minor | Little blue penguin | | 37083 | Aves; Neognathae; Neo | GCA_010080355.1 | NCBI | BGI_Emin.V1 | Scaffold | 31.01.20 | BGI-Shenzhen | 95403 | 21127646 |
| HLeudNov1 | Eudyptula novaehollandiae | Australian little penguin | Spheniscus novaeh | 2052820 | Aves; Neognathae; Neo | GCA_010078495.1 | NCBI | BGI_Enov.V1 | Scaffold | 31.01.20 | BGI-Shenzhen | 134160 | 29280209 |
| HLeulNig1 | Eulacestoma nigropectus | wattled ploughbill | Eulacestoma nigrip | 461239 | Aves; Neognathae; Neo | GCA_013397775.1 | NCBI | ASM1339777v1 | Scaffold | 10.07.20 | B10K Consortium | 75916 | 1156832 |
| HLeupPer1 | Eupsittula pertinax | brown-throated parakeet | Aratinga pertinax | 492513 | Aves; Neognathae; Neo | GCA_011317185.1 | NCBI | ASM1131718v1 | Scaffold | 16.03.20 | IRIDIAN GENOMES | 70940 | 9066519 |
| eurHel1 | Eurypyga helias | sunbittern | | 54383 | Aves; Neognathae; Neo | GCF_000690775.1 | NCBI | ASM69077v1 | Scaffold | 13.05.14 | BGI | 24402 | 47243 |
| HLeurGul1 | Eurystomus gularis | Blue throated roller | | 325343 | Aves; Neognathae; Neo | GCA_013400335.1 | NCBI | ASM1340033v1 | Scaffold | 10.07.20 | B10K Consortium | 57880 | 197888 |

### Supplementary Table 8: Bird genomes aligned to the zebra finch T2T assembly.

The reference species is in bold.

| Assembly name | Species | Common name | Other species names | Species Taxonomy ID | Taxonomic Lineage | NCBI accession | Source of assembly | NCBI assembly name | NCBI assembly status | Submission date | Submitter organization | contig N50 (bp) | scaffold N50 (bp) |
|---|---|---|---|---|---|---|---|---|---|---|---|---|---|
| HLexcChin1B | Excalfactoria chinensis | Blue-breasted quail | Coturnix sinensis,C | 46218 | Aves; Neognathae; Gall | GCF_039878825.1 | NCBI | bCotChi1.hap2 | Chromosome | 31.05.24 | Vertebrate Genomes Project | 7816141 | 86361526 |
| HLfalBia1 | Falco biarmicus | lanner falcon | | 345155 | Aves; Neognathae; Neo | GCA_023638135.1 | NCBI | bFalBia1.pri | Chromosome | 02.06.22 | Vertebrate Genomes Project | 24892811 | 91472507 |
| HLfalCenc1 | Falco cenchroides | Nankeen kestrel | | 148593 | Aves; Neognathae; Neo | GCA_025727955.1 | NCBI | ASM2572795v1 | Scaffold | 17.10.22 | Iridian Genomes | 34929 | 90928354 |
| HLfalChe2 | Falco cherrug | Saker falcon | | 345164 | Aves; Neognathae; Neo | GCA_023634085.1 | NCBI | bFalChe1.pri | Chromosome | 02.06.22 | Vertebrate Genomes Project | 21245687 | 92426045 |
| HLfalEleo1 | Falco eleonorae | Eleonoras falcon | | 495946 | Aves; Neognathae; Neo | GCA_045787805.1 | NCBI | ASM4578780v1 | Scaffold | 06.12.24 | Bird 10,000 Genomes (B10K | 205385 | 26400415 |
| HLfalNau1 | Falco naumanni | lesser kestrel | | 148594 | Aves; Neognathae; Neo | GCF_017639655.2 | NCBI | bFalNau1.pat | Chromosome | 30.03.21 | Vertebrate Genomes Project | 13754753 | 91761059 |
| HLfalPel1 | Falco pelegrinoides | Barbary falcon | Falco peregrinus pe | 491646 | Aves; Neognathae; Neo | GCA_024432695.1 | NCBI | Barbary10X.pri | Scaffold | 25.07.22 | New York University Abu Dh | 127856 | 26062782 |
| HLfalPer2 | Falco peregrinus | peregrine falcon | Wanderfalke,pereg | 8954 | Aves; Neognathae; Neo | GCA_012488915.1 | NCBI | Fperegrinus_1.0 | Scaffold | 08.04.20 | Environmental Genomics Of | 88635 | 194737 |
| HLfalPer3 | Falco peregrinus | peregrine falcon | Wanderfalke,pereg | 8954 | Aves; Neognathae; Neo | GCA_023634155.1 | NCBI | bFalPer1.pri | Chromosome | 02.06.22 | Vertebrate Genomes Project | 15744644 | 93682670 |
| HLfalPunc1 | Falco punctatus | Mauritius kestrel | | 148596 | Aves; Neognathae; Neo | GCA_963210335.1 | NCBI | bFalPun1.1 | Chromosome | 19.08.23 | WELLCOME SANGER INST | 4755657 | 92385878 |
| HLfalRus1 | Falco rusticolus | gyrfalcon | | 120794 | Aves; Neognathae; Neo | GCA_015220075.1 | NCBI | bFalRus1.pri | Chromosome | 03.11.20 | Vertebrate Genomes Project | 15323486 | 91094845 |
| HLfalSpar1 | Falco sparverius | American kestrel | Cerchneis sparveria | 56350 | Aves; Neognathae; Neo | GCA_034782035.1 | NCBI | ASM3478203v1 | Scaffold | 28.12.23 | Iridian Genomes | 3001 | 37382377 |
| HLfalTin1 | Falco tinnunculus | common kestrel | Turmfalke | 100819 | Aves; Neognathae; Neo | GCA_010332995.1 | NCBI | FalTin1.0 | Scaffold | 04.02.20 | GEROMICS | 37053 | 21232185 |
| HLfalTinn2A | Falco tinnunculus | Common kestrel | Turmfalke | 100819 | Aves; Neognathae; Neo | GCA_976974455.1 | NCBI | bFalTin1.hap1.1 | Chromosome | 26.10.25 | WELLCOME SANGER INST | 4874000 | 91707238 |
| HLfalFro1 | Falcunculus frontatus | Eastern shriketit | Eastern shrike-tit,cr | 254539 | Aves; Neognathae; Neo | GCA_013398115.1 | NCBI | ASM1339811v1 | Scaffold | 10.07.20 | B10K Consortium | 150458 | 1193676 |
| HLficAlbi1 | Ficedula albicilla | Taiga flycatcher | Muscicapa albicilla | 393706 | Aves; Neognathae; Neo | GCA_045788055.1 | NCBI | ASM4578805v1 | Scaffold | 06.12.24 | Bird 10,000 Genomes (B10K | 138453 | 8770596 |
| ficAlb2 | Ficedula albicollis | Collared flycatcher | | 59894 | Aves; Neognathae; Neo | GCF_000247815.1 | NCBI | FicAlb1.5 | Chromosome | 27.06.13 | Uppsala University | 410964 | 6542656 |
| HLficHypo1 | Ficedula hypoleuca | European pied flycatcher | Motacilla hypoleuca | 46689 | Aves; Neognathae; Neo | GCA_045784345.1 | NCBI | ASM4578434v1 | Scaffold | 06.12.24 | Bird 10,000 Genomes (B10K | 141933 | 7111233 |
| HLfloFus1 | Florisuga fusca | black jacobin | Florisuga fuscus | 689215 | Aves; Neognathae; Neo | GCA_038090715.1 | https://www.biorxiv.org/content/10.1101/2024.08.30.610474v1 | | | 20.07.19 | | 197428 | 23868549 |
| HLforRuf1 | Formicarius rufipectus | Rufous breasted antthrush | | 1118560 | Aves; Neognathae; Neo | GCA_013399695.1 | NCBI | ASM1339969v1 | Scaffold | 10.07.20 | B10K Consortium | 79409 | 836584 |
| HLfraArc1 | Fratercula arctica | Atlantic puffin | Alca arctica | 28701 | Aves; Neognathae; Neo | GCA_905066775.2 | NCBI | FratArc_v2 | Scaffold | 28.07.21 | University of Oslo | 98300 | 105661561 |
| HLfraCirr1 | Fratercula cirrhata | tufted puffin | Lunda cirrhata,Alca | 43311 | Aves; Neognathae; Neo | GCA_014363165.1 | NCBI | F_cirrhata_scaffold_01 | Scaffold | 22.08.20 | Environmental Genomics Of | 19680 | 54950 |
| HLfreMag1 | Fregata magnificens | Magnificent frigatebird | | 37042 | Aves; Neognathae; Neo | GCA_013389945.1 | NCBI | ASM1338994v1 | Scaffold | 06.07.20 | B10K Consortium | 35511 | 145412 |
| HLfreMino1 | Fregata minor | Great frigatebird | Pelecanus minor | 57241 | Aves; Neognathae; Neo | GCA_057588175.1 | NCBI | ASM5758817v1 | Scaffold | 16.05.26 | Iridian Genomes | 42172 | 83907473 |
| HLfreGral1 | Fregetta grallaria | White-bellied storm-petrel | Procellaria grallaria | 79628 | Aves; Neognathae; Neo | GCA_013399335.1 | NCBI | ASM1339933v1 | Scaffold | 10.07.20 | B10K Consortium | 15821 | 342041 |
| HLfriCoel2 | Fringilla coelebs | Chaffinch | Buchfink | 37598 | Aves; Neognathae; Neo | GCA_963513975.1 | NCBI | bFriCoe1.1 | Chromosome | 28.09.23 | WELLCOME SANGER INST | 3733973 | 73246393 |
| HLfriCoeCoe1 | Fringilla coelebs coelebs | chaffinch | Buchfink | 1471794 | Aves; Neognathae; Neo | GCA_015532645.1 | NCBI | FrCoel | Chromosome | 17.11.20 | Museo Nacional de Ciencias | 67082 | 68853404 |
| HLfriMont1A | Fringilla montifringilla | Brambling | | 36255 | Aves; Neognathae; Neo | GCA_988331165.1 | NCBI | bFriMon1.hap1.1 | Chromosome | 05.10.26 | WELLCOME SANGER INST | 34570150 | 75789057 |
| HLfulAtr1 | Fulica atra | Eurasian coot | common coot | 9121 | Aves; Neognathae; Neo | GCA_013372525.1 | NCBI | Fatr_1.0 | Scaffold | 24.06.20 | University of Illinois at Urban | 246158 | 6390841 |
| fulGla1 | Fulmarus glacialis | Northern fulmar | Fulmaris glacialis | 30455 | Aves; Neognathae; Neo | GCF_000690835.1 | NCBI | ASM69083v1 | Scaffold | 13.05.14 | BGI | 25926 | 47208 |
| HLfulRufi1 | Fulvetta ruficapilla | Spectacled fulvetta | Alcippe ruficapilla,S | 204793 | Aves; Neognathae; Neo | GCA_042477295.1 | NCBI | Fruf_v1 | Scaffold | 02.10.24 | Kumming Institute of Zoolog | 18795193 | 75915673 |
| HLfurFig1 | Furnarius figulus | Wing banded hornero | | 463165 | Aves; Neognathae; Neo | GCA_013397465.1 | NCBI | ASM1339746v1 | Scaffold | 10.07.20 | B10K Consortium | 55547 | 650940 |
| HLfurRuf1 | Furnarius rufus | Rufous hornero | | 81886 | Aves; Neognathae; Neo | GCA_041053205.1 | https://www.biorxiv.org/content/10.1101/2024.08.30.610474v1 | | | 12.03.20 | | 90354 | 12397575 |
| HLgalDea1 | Galbula dea | Paradise jacamar | Alcedo dea | 1109041 | Aves; Neognathae; Neo | GCA_013399015.1 | NCBI | ASM1339901v1 | Scaffold | 10.07.20 | B10K Consortium | 251170 | 1175606 |
| HLgalGall1 | Gallinago gallinago | Common snipe | Capella gallinago,S | 107377 | Aves; Neognathae; Neo | GCA_986504185.1 | NCBI | bGalGai2.1 | Chromosome | 01.09.26 | Genoscope CEA | 32915842 | 33841735 |
| HLgalChl1A | Gallinula chloropus | Common moorhen | Fulica chloropus | 9123 | Aves; Neognathae; Neo | GCA_964237585.1 | NCBI | bGalChl1.hap1.1 | Chromosome | 31.08.24 | WELLCOME SANGER INST | 3673000 | 90336355 |
| HLgalGal7 | Gallus gallus | chicken | Gallus gallus dome | 9031 | Aves; Neognathae; Gall | GCF_016699485.2 | NCBI | bGalGal1.mat.broiler.GRCg7 | Chromosome | 19.01.21 | Vertebrate Genomes Project | 18834961 | 90861225 |
| HLgalGal8 | Gallus gallus | Chicken | dwarf Leghorn chic | 9031 | Aves; Neognathae; Gall | GCF_016700215.2 | NCBI | bGalGal1.pat.whiteleghornla | Chromosome | 01.10.21 | Vertebrate Genomes Project | 17744542 | 90563926 |
| galGal6 | Gallus gallus | chicken | red junglefowl,bant | 9031 | Aves; Neognathae; Gall | GCF_000002315.5 | NCBI | GRCg6a | Chromosome | 27.03.18 | Genome Reference Consort | 17655422 | 20785086 |
| HLgarGlan1A | Garrulus glandarius | Eurasian jay | Corvus glandarius | 56783 | Aves; Neognathae; Neo | GCA_987195975.1 | NCBI | bGarGla1.hap1.1 | Chromosome | 08.09.26 | WELLCOME SANGER INST | 45347863 | 68395236 |
| HLgavAdam2 | Gavia adamsii | Yellow-billed loon | Colymbus adamsii | 372293 | Aves; Neognathae; Neo | GCA_982554905.1 | NCBI | B10K-D-NHMO-2 | Scaffold | 04.05.26 | Center for Evolutionary Holo | 170112 | 17478523 |
| HLgavStel3B | Gavia stellata | Red-throated loon | Colymbus stellatus | 37040 | Aves; Neognathae; Neo | GCF_030936135.1 | NCBI | bGavSte3.hap2 | Chromosome | 30.08.23 | Vertebrate Genomes Project | 13765203 | 50637386 |
| gavSte1 | Gavia stellata | red-throated loon | | 37040 | Aves; Neognathae; Neo | GCF_000690875.1 | NCBI | ASM69087v1 | Scaffold | 13.05.14 | BGI | 24321 | 45523 |
| HLgelNilo1 | Gelochelidon nilotica | Gull-billed tern | Sterna nilotica | 126865 | Aves; Neognathae; Neo | GCA_045787485.1 | NCBI | ASM4578748v1 | Scaffold | 06.12.24 | Bird 10,000 Genomes (B10K | 233686 | 16281963 |
| HLgeoCal1 | Geococcyx californianus | greater roadrunner,roadrunner | Saurothera californ | 8947 | Aves; Neognathae; Neo | GCA_013389885.1 | NCBI | ASM1338988v1 | Scaffold | 06.07.20 | B10K Consortium | 47040 | 59473 |
| HLgeoCitr1A | Geokichla citrina | Orange-headed thrush | Zoothera citrina,Tu | 1743270 | Aves; Neognathae; Neo | GCA_987211125.1 | NCBI | bGeoCit1.hap1.1 | Chromosome | 08.09.26 | WELLCOME SANGER INST | 14842328 | 64278777 |
| geoFor1 | Geospiza fortis | medium ground-finch | | 48883 | Aves; Neognathae; Neo | GCF_000277835.1 | NCBI | GeoFor_1.0 | Scaffold | 25.07.12 | Beijing Genomics Institute | 30521 | 5255844 |
| HLgeoPhil1 | Geothlypis philadelphia | Mourning warbler | Sylvia philadelphia, | 245564 | Aves; Neognathae; Neo | GCA_051175835.1 | NCBI | bGeoPhi1_p1.1 | Contig | 02.07.25 | Canada's national platform f | 5709434 | 5709434 |
| HLgeoTri1 | Geothlypis trichas | common yellowthroat | 1766),Geothlypis tr | 135433 | Aves; Neognathae; Neo | GCA_009764595.1 | NCBI | bGeoTri1.pri | Chromosome | 19.12.19 | G10K | 3247339 | 72541719 |
| HLgerErem1A | Geronticus eremita | Northern bald ibis | Upupa eremita | 100822 | Aves; Neognathae; Neo | GCA_988323815.1 | NCBI | bGerEre1.hap1.1 | Chromosome | 03.10.26 | WELLCOME SANGER INST | 38234558 | 101949041 |
| HLglaPra1 | Glareola pratincola | Collared pratincole | | 43316 | Aves; Neognathae; Neo | GCA_013401295.1 | NCBI | ASM1340129v1 | Scaffold | 10.07.20 | B10K Consortium | 39898 | 411631 |
| HLglaBra1 | Glaucidium brasilianum | ferruginous pygmy-owl | | 78217 | Aves; Neognathae; Neo | GCA_013399595.1 | NCBI | ASM1339959v1 | Scaffold | 10.07.20 | B10K Consortium | 74988 | 1600682 |
| HLgorGoi1 | Gorsachius goisagi | Japanese night-heron | | 1215352 | Aves; Neognathae; Neo | GCA_018403395.1 | NCBI | G_goisagi_scaffold_01 | Scaffold | 31.03.21 | Environmental Genomics Of | 42983 | 73010 |
| HLgorMagn1 | Gorsachius magnificus | White-eared night heron | Oroanassa magnifi | 887050 | Aves; Neognathae; Neo | GCA_034008185.1 | NCBI | SYSU_GOM | Chromosome | 01.12.23 | Sun Yat-sen University | 18463888 | 84772300 |
| HLgraVar1 | Grallaria varia | variegated antpitta | | 117165 | Aves; Neognathae; Neo | GCA_013396735.1 | NCBI | ASM1339673v1 | Scaffold | 10.07.20 | B10K Consortium | 64146 | 482390 |
| HLgraPic1 | Grantiella picta | Painted honeyeater | | 266360 | Aves; Neognathae; Neo | GCA_013397955.1 | NCBI | ASM1339795v1 | Scaffold | 10.07.20 | B10K Consortium | 100624 | 1131194 |
| HLgruAme1 | Grus americana | Whooping crane | Ardea americana,G | 9117 | Aves; Neognathae; Neo | GCA_013390085.1 | NCBI | ASM1339008v1 | Scaffold | 06.07.20 | B10K Consortium | 46954 | 266481 |
| HLgruAmer2 | Grus americana | Whooping crane | Grus americanus,A | 9117 | Aves; Neognathae; Neo | GCF_028858705.1 | NCBI | bGruAme1.mat | Chromosome | 24.02.23 | Vertebrate Genomes Project | 28324902 | 82903739 |
| HLgruGru1A | Grus grus | Eurasian crane | Ardea grus | 40816 | Aves; Neognathae; Neo | GCA_964106855.1 | NCBI | bGruGru1.hap1.1 | Chromosome | 06.06.24 | WELLCOME SANGER INST | 3365458 | 83713171 |

### Supplementary Table 8: Bird genomes aligned to the zebra finch T2T assembly.

The reference species is in bold.

| Assembly name | Species | Common name | Other species names | Species Taxonomy ID | Taxonomic Lineage | NCBI accession | Source of assembly | NCBI assembly name | NCBI assembly status | Submission date | Submitter organization | contig N50 (bp) | scaffold N50 (bp) |
|---|---|---|---|---|---|---|---|---|---|---|---|---|---|
| HLgruJapo1 | Grus japonensis | Red-crowned crane | Japanese crane,Ar | 30415 | Aves; Neognathae; Neo | GCA_045298695.1 | NCBI | Grus japonensis_ver3.0 | Scaffold | 22.08.24 | National Institute for Environ | 19894845 | 82897315 |
| HLgruNig1 | Grus nigricollis | black-necked crane | | 40817 | Aves; Neognathae; Neo | GCA_004360235.1 | NCBI | ASM436023v1 | Scaffold | 22.03.19 | Sichuan University | 17886166 | 17886166 |
| HLguaGua1 | Guaruba guarouba | Golden parakeet | Aratinga guarouba | 51906 | Aves; Neognathae; Neo | GCA_011800095.1 | NCBI | ASM1180009v1 | Scaffold | 31.03.20 | IRIDIAN GENOMES | 126760 | 9320406 |
| HLguaGuar2 | Guaruba guarouba | Golden parakeet | Aratinga guarouba, | 51906 | Aves; Neognathae; Neo | GCA_045345405.1 | NCBI | bGuaGua1 haplotype 1 | Chromosome | 02.12.24 | Genomics of Brazilian Biodiv | 33341676 | 109727540 |
| HLgubCris1 | Gubernatrix cristata | Yellow cardinal | | 555261 | Aves; Neognathae; Neo | GCA_041475435.1 | NCBI | Gcri1.0 | Contig | 26.08.24 | University of Potsdam | 26459013 | 26459013 |
| HLgymCal1 | Gymnogyps californianus | California condor | | 33616 | Aves; Neognathae; Neo | DNA Zoo Consortium | DNA Zoo Consortium | | | 21.10.21 | | 17075248 | 85346818 |
| HLgymTib1 | Gymnorhina tibicen | Australian magpie | Cracticus tibicen | 9132 | Aves; Neognathae; Neo | GCA_013399875.1 | NCBI | ASM1339987v1 | Scaffold | 10.07.20 | B10K Consortium | 140542 | 1191429 |
| HLgypBarb1 | Gypaetus barbatus | Lammergeier | Vultur barbatus,Lae | 33610 | Aves; Neognathae; Neo | GCA_028022735.1 | NCBI | bGypBar2.pri | Chromosome | 31.01.23 | Vertebrate Genomes Project | 18064636 | 52189775 |
| HLgypAfri1 | Gyps africanus | White-backed vulture | | 43490 | Aves; Neognathae; Neo | GCA_041146915.1 | NCBI | Meer_Gafri2_1 | Scaffold | 08.08.24 | Wageningen University and | 22038010 | 22038010 |
| HLgypHim1 | Gyps himalayensis | Himalayan griffon | | 36248 | Aves; Neognathae; Neo | GCA_021398385.1 | NCBI | ASM2139838v1 | Contig | 10.01.22 | Wuhan University | 3972749 | 3972749 |
| HLhaeOstr1A | Haematopus ostralegus | Eurasian oystercatcher | | 31908 | Aves; Neognathae; Neo | GCA_976988815.1 | NCBI | bHaeOst1.hap1.1 | Chromosome | 08.11.25 | WELLCOME SANGER INST | 4836579 | 87398943 |
| HLhaeMex1 | Haemorhous mexicanus | House finch | Carpodacus mexica | 30427 | Aves; Neognathae; Neo | GCF_027477595.1 | NCBI | bHaeMex1.pri | Chromosome | 29.12.22 | Vertebrate Genomes Project | 16787335 | 77212160 |
| HLhalSen1 | Halcyon senegalensis | Woodland kingfisher | | 342381 | Aves; Neognathae; Neo | GCA_013397595.1 | NCBI | ASM1339759v1 | Scaffold | 10.07.20 | B10K Consortium | 95631 | 2050318 |
| HLhalAlb2 | Haliaeetus albicilla | white-tailed eagle | Falco albicilla | 8969 | Aves; Neognathae; Neo | GCA_013398555.1 | NCBI | ASM1339855v1 | Scaffold | 10.07.20 | B10K Consortium | 134899 | 4551471 |
| HLhalAlbi3 | Haliaeetus albicilla | White-tailed eagle | Falco albicilla | 8969 | Aves; Neognathae; Neo | GCF_947461875.1 | NCBI | bHalAlb1.1 | Chromosome | 06.12.22 | WELLCOME SANGER INST | 4576000 | 44398590 |
| halLeu1 | Haliaeetus leucocephalus | bald eagle | | 52644 | Aves; Neognathae; Neo | GCF_000737465.1 | NCBI | Haliaeetus_leucocephalus-4 | Scaffold | 04.08.14 | The Bald Eagle Consortium | 105493 | 9145499 |
| HLhalPel1 | Haliaeetus pelagicus | Stellers sea-eagle | Aquila pelagica,Tha | 52647 | Aves; Neognathae; Neo | GCA_014363185.1 | NCBI | H_pelagicus_scaffold_01 | Scaffold | 22.08.20 | Environmental Genomics Of | 86631 | 179278 |
| HLharHarp1 | Harpia harpyja | Harpy eagle | Vultur harpyja | 202280 | Aves; Neognathae; Neo | GCF_026419915.1 | NCBI | bHarHar1 primary haplotype | Chromosome | 27.11.22 | Vertebrate Genomes Project | 16799191 | 58111031 |
| HLhelExor1A | Heliangelus exortis | tourmaline sunangel | Trochilus exortis | 472823 | Aves; Neognathae; Neo | GCF_036169615.1 | NCBI | bHelExo1.hap1 | Chromosome | 26.01.24 | Vertebrate Genomes Project | 8413062 | 73898144 |
| HLhelFul1 | Heliornis fulica | sungrebe | | 54369 | Aves; Neognathae; Neo | GCA_013399135.1 | NCBI | ASM1339913v1 | Scaffold | 10.07.20 | B10K Consortium | 53463 | 389526 |
| HLhemVir1 | Hemignathus virens | Hawaii amakihi | Chlorodrepanis vire | 64799 | Aves; Neognathae; Neo | GCA_003286495.1 | NCBI | ASM328649v1 | Scaffold | 02.07.18 | Smithsonian Institution NZP | 23480 | 69780276 |
| HLhemWil1 | Hemignathus wilsoni | Akiapolaau | Chlorodrepanis vire | 2518271 | Aves; Neognathae; Neo | GCA_009690805.1 | NCBI | HemiWil1.0 | Scaffold | 22.11.19 | Smithsonian Institution | 69851 | 3340285 |
| HLhemCom1 | Hemiprocne comata | whiskered treeswift | | 243314 | Aves; Neognathae; Neo | GCA_013396855.1 | NCBI | | | 13.02.18 | | 58948 | 355677 |
| HLhemCom2 | Hemiprocne comata | Whiskered treeswift | Cypselus comatus | 243314 | Aves; Neognathae; Neo | GCA_020745705.1 | NCBI | bHemCom1.pri.cur | Chromosome | 05.11.21 | Vertebrate Genomes Project | 20531774 | 91346199 |
| HLherCac1 | Herpetotheres cachinnans | Laughing falcon | | 56343 | Aves; Neognathae; Neo | GCA_013399355.1 | NCBI | ASM1339935v1 | Scaffold | 10.07.20 | B10K Consortium | 61768 | 1830427 |
| HLhetAtr1 | Heteronetta atricapilla | Black headed duck | | 555264 | Aves; Neognathae; Gall | GCA_011075105.1 | NCBI | BPBGC_Hatr_1.0 | Chromosome | 10.03.20 | Brood Parasitic Bird Genome | 151401 | 23364606 |
| HLhimHim2 | Himantopus himantopus | black-winged stilt | | 225398 | Aves; Neognathae; Neo | GCA_013400095.1 | NCBI | ASM1340009v1 | Scaffold | 10.07.20 | B10K Consortium | 79248 | 712820 |
| HLhimHim1 | Himantopus himantopus leuco | black-winged stilt | Himantopus leucoc | 507594 | Aves; Neognathae; Neo | GCA_003993805.1 | NCBI | UO_Hhiman_2.0 | Scaffold | 04.01.19 | University of Otago | 36551 | 99457149 |
| HLhipIct1 | Hippolais icterina | icterine warbler | Hippolais hippolais | 68497 | Aves; Neognathae; Neo | GCA_013400075.1 | NCBI | ASM1340007v1 | Scaffold | 10.07.20 | B10K Consortium | 64762 | 494139 |
| HLhirRus2 | Hirundo rustica | Barn swallow | Rauchschwalbe | 43150 | Aves; Neognathae; Neo | GCA_015227805.1 | NCBI | bHirRus1.pri | Chromosome | 04.11.20 | Vertebrate Genomes Project | 2794774 | 76187387 |
| HLhirRus1 | Hirundo rustica rustica | Barn swallow | Rauchschwalbe | 333673 | Aves; Neognathae; Neo | GCA_003692655.1 | NCBI | Chelidonia | Scaffold | 29.10.18 | University of Milan | 6124600 | 25954216 |
| HLhydTet1 | Hydrobates tethys | Wedge-rumped storm-petrel | Oceanodroma tethy | 79633 | Aves; Neognathae; Neo | GCA_013397025.1 | NCBI | ASM1339702v1 | Scaffold | 10.07.20 | B10K Consortium | 54514 | 372486 |
| HLhylPra1 | Hylia prasina | green hylia | | 208073 | Aves; Neognathae; Neo | GCA_013397195.1 | NCBI | ASM1339719v1 | Scaffold | 10.07.20 | B10K Consortium | 64125 | 688804 |
| HLhylMust1A | Hylocichla mustelina | Wood thrush | Turdus mustelinus, | 172420 | Aves; Neognathae; Neo | GCA_062020866.1 | NCBI | bHylMus1.hap1 | Chromosome | 06.10.26 | Vertebrate Genomes Project | 23350931 | 63873095 |
| HLhypOkin1 | Hypotaenidia okinawae | Okinawa rail | Gallirallus okinawae | 2861861 | Aves; Neognathae; Neo | GCA_027925045.1 | NCBI | Gokinawae_1.0 | Scaffold | 22.12.22 | National Institute for Environ | 20705417 | 101781984 |
| HLhypOwst1 | Hypotaenidia owstoni | Guam rail | Rallus owstoni,Gall | 2901174 | Aves; Neognathae; Neo | GCA_046605145.1 | NCBI | ASM4660514v1 | Contig | 12.01.25 | Iridian Genomes | 35906214 | 35906214 |
| HLibiStr1 | Ibidorhyncha struthersii | Ibisbill | | 425643 | Aves; Neognathae; Neo | GCA_013398815.1 | NCBI | ASM1339881v1 | Scaffold | 10.07.20 | B10K Consortium | 64861 | 514623 |
| HLichAudo1 | Ichthyaetus audouinii | Audouins gull | Larus audouinii | 1288292 | Aves; Neognathae; Neo | GCA_045787045.1 | NCBI | ASM4578704v1 | Scaffold | 06.12.24 | Bird 10,000 Genomes (B10K | 203005 | 23132222 |
| HLichIcht1 | Ichthyaetus ichthyaetus | Great black-headed gull | Larus ichthyaetus | 126702 | Aves; Neognathae; Neo | GCA_982556625.1 | NCBI | B10K-USNM-639719 | Scaffold | 02.05.26 | Center for Evolutionary Holo | 151757 | 1946236 |
| HLiduCali1 | Iduna caligata | Booted warbler | Sylvia caligata,Idun | 1110374 | Aves; Neognathae; Neo | GCA_045787885.1 | NCBI | ASM4578788v1 | Scaffold | 06.12.24 | Bird 10,000 Genomes (B10K | 139226 | 12576810 |
| HLifrKow1 | Ifrita kowaldi | blue-capped ifrita | | 461245 | Aves; Neognathae; Neo | GCA_013398055.1 | NCBI | ASM1339805v1 | Scaffold | 10.07.20 | B10K Consortium | 103033 | 424487 |
| HLillCle1 | Illadopsis cleaveri | blackcap illadopsis | | 201329 | Aves; Neognathae; Neo | GCA_013399915.1 | NCBI | ASM1339991v1 | Scaffold | 10.07.20 | B10K Consortium | 45419 | 377149 |
| HLindInd2 | Indicator indicator | Greater honeyguide | Cuculus indicator | 1002788 | Aves; Neognathae; Neo | GCA_027791375.1 | NCBI | UM_Iind_1.0 | Chromosome | 13.01.23 | Brood Parasitic Bird Genome | 8710530 | 38137700 |
| HLindMac1 | Indicator maculatus | spotted honeyguide | Indicator maculates | 545262 | Aves; Neognathae; Neo | GCA_013399975.1 | NCBI | ASM1339997v1 | Scaffold | 10.07.20 | B10K Consortium | 65219 | 462551 |
| HLireCya1 | Irena cyanogastra | fairy bluebird | Irena cyanogaster | 175120 | Aves; Neognathae; Neo | GCA_013397155.1 | NCBI | ASM1339715v1 | Scaffold | 10.07.20 | B10K Consortium | 128716 | 552862 |
| HLjacJac1 | Jacana jacana | wattled jacana | Parra jacana | 54508 | Aves; Neognathae; Neo | GCA_013400555.1 | NCBI | ASM1340055v1 | Scaffold | 10.07.20 | B10K Consortium | 31221 | 126631 |
| HLjunHye1 | Junco hyemalis | dark-eyed junco | | 40217 | Aves; Neognathae; Neo | GCA_003829775.1 | NCBI | ASM382977v1 | Scaffold | 26.11.18 | National Museum of Natural | 80164 | 71317294 |
| HLjynTorq1A | Jynx torquilla | Eurasian wryneck | | 189526 | Aves; Neognathae; Neo | GCA_988943385.1 | NCBI | bJynTor1.hap1.1 | Chromosome | 21.10.26 | WELLCOME SANGER INST | 5200937 | 40583298 |
| HLlagRubr1 | Lagonosticta rubricata | African firefinch | Fringilla rubricata | 247514 | Aves; Neognathae; Neo | GCA_981464375.1 | NCBI | B10K-LU-20-04 | Scaffold | 01.03.26 | B10K project | 102269 | 4449449 |
| HLlagLeu1 | Lagopus leucura | white-tailed ptarmigan | Lagopus leucurus | 30410 | Aves; Neognathae; Gall | GCF_019238085.1 | NCBI | USGS_WTPT01 | Scaffold | 15.07.21 | United States Geological Su | 214153 | 36287040 |
| HLlagMut1 | Lagopus muta | rock ptarmigan | Tetrao mutus | 64668 | Aves; Neognathae; Gall | GCA_023343835.1 | NCBI | bLagMut1 primary | Chromosome | 12.05.22 | Vertebrate Genomes Project | 17905263 | 71229700 |
| HLlamSup1 | Lamprotornis superbus | Superb starling | | 245042 | Aves; Neognathae; Neo | GCA_015883425.1 | NCBI | CU_Lasu_v1 | Scaffold | 09.12.20 | Columbia University | 150333 | 4390367 |
| HLlanCol1 | Lanius collurio | red-backed shrike | | 56324 | Aves; Neognathae; Neo | GCA_020086605.1 | NCBI | ASM2008660v1 | Scaffold | 21.09.21 | BGI | 143569 | 23147665 |
| HLlanCris1 | Lanius cristatus | Brown shrike | | 337178 | Aves; Neognathae; Neo | GCA_982555685.1 | NCBI | B10K-DU-013-48 | Scaffold | 29.04.26 | Center for Evolutionary Holo | 163295 | 13786630 |
| HLlanLud1 | Lanius ludovicianus | Loggerhead shrike | | 28713 | Aves; Neognathae; Neo | GCA_013397235.1 | NCBI | ASM1339723v1 | Scaffold | 10.07.20 | B10K Consortium | 98065 | 684974 |
| HLlanPhoe1 | Lanius phoenicuroides | Red-tailed shrike | Lanius isabellinus p | 3150054 | Aves; Neognathae; Neo | GCA_045788165.1 | NCBI | ASM4578816v1 | Scaffold | 06.12.24 | Bird 10,000 Genomes (B10K | 193607 | 13976961 |
| HLlarArg1A | Larus argentatus | European herring gull | | 35669 | Aves; Neognathae; Neo | GCA_964417175.1 | NCBI | bLarArg3.hap1.1 | Chromosome | 05.12.24 | WELLCOME SANGER INST | 3525167 | 88668981 |
| HLlarCach1 | Larus cachinnans | Caspian gull | Larus cachinnans c | 119609 | Aves; Neognathae; Neo | GCA_045783775.1 | NCBI | ASM4578377v1 | Scaffold | 06.12.24 | Bird 10,000 Genomes (B10K | 208743 | 17826151 |
| HLlarCanu1A | Larus canus | Mew gull | | 28681 | Aves; Neognathae; Neo | GCA_966204495.1 | NCBI | bLarCan2.hap1.1 | Chromosome | 24.08.25 | WELLCOME SANGER INST | 3838233 | 88504857 |

### Supplementary Table 8: Bird genomes aligned to the zebra finch T2T assembly.

The reference species is in bold.

| Assembly name | Species | Common name | Other species names | Species Taxonomy ID | Taxonomic Lineage | NCBI accession | Source of assembly | NCBI assembly name | NCBI assembly status | Submission date | Submitter organization | contig N50 (bp) | scaffold N50 (bp) |
|---|---|---|---|---|---|---|---|---|---|---|---|---|---|
| HLlarFus1 | Larus fuscus | Lesser black-backed gull | | 8915 | Aves; Neognathae; Neo | GCA_963932225.1 | NCBI | bLarFus1.1 | Chromosome | 07.02.24 | WELLCOME SANGER INST | 3570916 | 86500895 |
| HLlarGlau1A | Larus glaucescens | Glaucous-winged gull | | 119606 | Aves; Neognathae; Neo | GCA_965654385.1 | NCBI | bLarGla1.hap1.1 | Chromosome | 03.08.25 | WELLCOME SANGER INST | 3410995 | 85721269 |
| HLlarHype1A | Larus hyperboreus | Glaucous gull | | 119637 | Aves; Neognathae; Neo | GCA_965654215.1 | NCBI | bLarHyp1.hap1.1 | Chromosome | 03.08.25 | WELLCOME SANGER INST | 2840269 | 85666633 |
| HLlarMari1A | Larus marinus | Great black-backed gull | | 8912 | Aves; Neognathae; Neo | GCA_965649785.1 | NCBI | bLarMar3.hap1.1 | Chromosome | 31.07.25 | WELLCOME SANGER INST | 4327725 | 88539195 |
| HLlarMich1 | Larus michahellis | Yellow-legged gull | Larus argentatus m | 119627 | Aves; Neognathae; Neo | GCF_964199755.1 | NCBI | bLarMic1.1 | Chromosome | 14.07.24 | WELLCOME SANGER INST | 4216312 | 87713602 |
| HLlarOcci1A | Larus occidentalis | Western gull | | 126713 | Aves; Neognathae; Neo | GCA_965654455.1 | NCBI | bLarOcc1.hap1.1 | Chromosome | 03.08.25 | WELLCOME SANGER INST | 3779439 | 85627649 |
| HLlarSmi1 | Larus smithsonianus | American herring gull | Larus argentatus sm | 243888 | Aves; Neognathae; Neo | GCA_013400295.1 | NCBI | ASM1340029v1 | Scaffold | 10.07.20 | B10K Consortium | 59826 | 82245 |
| HLlarThay1 | Larus thayeri | Thayers gull | Larus glaucoides th | 126718 | Aves; Neognathae; Neo | GCA_045787305.1 | NCBI | ASM4578730v1 | Scaffold | 06.12.24 | Bird 10,000 Genomes (B10K | 131818 | 8468150 |
| HLlatJamCot1 | Laterallus jamaicensis coturnic | California black rail | Rallus jamaicensis, | 650015 | Aves; Neognathae; Neo | GCA_022605575.1 | NCBI | bLatJam1.0.p | Scaffold | 17.03.22 | UCLA | 7445194 | 21403927 |
| HLlatDis1A | Lathamus discolor | Swift parrot | Psittacus discolor | 678569 | Aves; Neognathae; Neo | GCF_037157495.1 | NCBI | bLatDis1.hap1 | Chromosome | 15.03.24 | Vertebrate Genomes Project | 19972387 | 126105786 |
| HLlatDis1B | Lathamus discolor | Swift parrot | Psittacus discolor | 678569 | Aves; Neognathae; Neo | GCA_037157625.1 | NCBI | bLatDis1.hap2 | Chromosome | 15.03.24 | Vertebrate Genomes Project | 25138706 | 129024758 |
| HLleiCela1 | Leiothlypis celata | Orange-crowned warbler | Vermivora celata,O | 62259 | Aves; Neognathae; Neo | GCA_051176495.1 | NCBI | bLeiCel1_p1.1 | Contig | 02.07.25 | Canada's national platform f | 11613869 | 11613869 |
| HLleiPere1 | Leiothlypis peregrina | Tennessee warbler | Vermivora peregrin | 1610824 | Aves; Neognathae; Neo | GCA_051176395.1 | NCBI | bLeiPer1_p1.1 | Contig | 02.07.25 | Canada's national platform f | 18951180 | 18951180 |
| HLleiRufi1 | Leiothlypis ruficapilla | Nashville warbler | Oreothlypis ruficap | 125952 | Aves; Neognathae; Neo | GCA_051176345.1 | NCBI | bOreRuf1_p1.1 | Contig | 02.07.25 | Canada's national platform f | 9737246 | 9737246 |
| HLleiArge1A | Leiothrix argentauris | Silver-eared mesia | Mesia argentauris | 201335 | Aves; Neognathae; Neo | GCA_988323775.1 | NCBI | bLeiArg1.hap1.1 | Chromosome | 03.10.26 | WELLCOME SANGER INST | 33582765 | 69687349 |
| HLleiLut1 | Leiothrix lutea | red-billed leiothrix | Pekin robin | 36275 | Aves; Neognathae; Neo | GCA_013400445.1 | NCBI | ASM1340044v1 | Scaffold | 10.07.20 | B10K Consortium | 27764 | 297511 |
| HLlepCor1 | Lepidothrix coronata | blue-crowned manakin | Pipra coronata | 321398 | Aves; Neognathae; Neo | GCA_001604755.1 | NCBI | Lepidothrix_coronata-1.0 | Scaffold | 31.03.16 | McDonnell Genome Institute | 141849 | 4972619 |
| HLlepAsp1 | Leptocoma aspasia | Black sunbird | Cinnyris aspasia | 2585812 | Aves; Neognathae; Neo | GCA_013399835.1 | NCBI | ASM1339983v1 | Scaffold | 10.07.20 | B10K Consortium | 89252 | 743438 |
| HLlepDisc2B | Leptosomus discolor | Cuckoo roller | Cuculus discolor | 188344 | Aves; Neognathae; Neo | GCA_034619465.1 | NCBI | bLepDis1.hap2 | Chromosome | 27.12.23 | Vertebrate Genomes Project | 8826436 | 82124922 |
| lepDis1 | Leptosomus discolor | cuckoo roller | | 188344 | Aves; Neognathae; Neo | GCF_000691785.1 | NCBI | ASM69178v1 | Scaffold | 23.05.14 | BGI | 24735 | 62640 |
| HLlepVerr1 | Leptotila verreauxi | White-tipped dove | | 135631 | Aves; Neognathae; Neo | GCA_055773395.1 | NCBI | ASM5577339v1 | Scaffold | 10.03.26 | Bird 10,000 Genomes (B10K | 120012 | 403527 |
| HLleuLeuc1 | Leucogeranus leucogeranus | Siberian crane | white crane,Bugera | 3150944 | Aves; Neognathae; Neo | GCA_053455625.1 | NCBI | sysu_Leleuc_2.0 | Chromosome | 13.11.25 | SUN YAT-SEN UNIVERSITY | 21544053 | 83445140 |
| HLleuFuli1 | Leucophaeus fuliginosus | Lava gull | Larus fulginosus,La | 328047 | Aves; Neognathae; Neo | GCA_053573735.1 | NCBI | bLeucoFulig_1.0 | Chromosome | 21.11.25 | California Academy of Scien | 42764735 | 85146451 |
| HLleuRot1 | Leucopsar rothschildi | Bali myna | | 127929 | Aves; Neognathae; Neo | GCA_013397325.1 | NCBI | ASM1339732v1 | Scaffold | 10.07.20 | B10K Consortium | 93565 | 605901 |
| HLlicMelCas1 | Lichenostomus cassidix | helmeted honeyeater | Meliphaga cassidix | 1497555 | Aves; Neognathae; Neo | DNA Zoo Consortium | DNA Zoo Consortium | | | 30.09.20 | | 6736108 | 63800663 |
| HLlimLapp1A | Limosa lapponica | Bar-tailed godwit | Scolopax lapponica | 161683 | Aves; Neognathae; Neo | GCA_987196075.1 | NCBI | bLimLap1.hap1.1 | Chromosome | 08.09.26 | WELLCOME SANGER INST | 20852067 | 35790172 |
| HLlimLimo1A | Limosa limosa | Black-tailed godwit | Scolopax limosa,Uf | 161680 | Aves; Neognathae; Neo | GCA_987270375.1 | NCBI | bLimLim1.hap1.1 | Chromosome | 08.09.26 | WELLCOME SANGER INST | 30132381 | 34927945 |
| HLlinCann1A | Linaria cannabina | Eurasian linnet | Carduelis cannabin | 160757 | Aves; Neognathae; Neo | GCA_987195915.1 | NCBI | bLinCan2.hap1.1 | Chromosome | 08.09.26 | WELLCOME SANGER INST | 56749077 | 73534814 |
| HLlocLanc1 | Locustella lanceolata | Lanceolated warbler | Sylvia lanceolata | 260104 | Aves; Neognathae; Neo | GCA_045788125.1 | NCBI | ASM4578812v1 | Scaffold | 06.12.24 | Bird 10,000 Genomes (B10K | 134424 | 12835253 |
| HLlocNaev1A | Locustella naevia | Grasshopper warbler | Motacilla naevia | 260105 | Aves; Neognathae; Neo | GCA_990060706.1 | NCBI | bLocNae1.hap1.1 | Chromosome | 28.10.26 | WELLCOME SANGER INST | 39454318 | 79867398 |
| HLlocOch1 | Locustella ochotensis | Middendorffs grasshopper-warbler | | 187437 | Aves; Neognathae; Neo | GCA_013400155.1 | NCBI | ASM1340015v1 | Scaffold | 10.07.20 | B10K Consortium | 58272 | 653738 |
| HLlonOryz1 | Lonchura oryzivora | Java sparrow | Loxia oryzivora,Pad | 2820150 | Aves; Neognathae; Neo | GCA_056776775.1 | NCBI | ASM5677677v1 | Chromosome | 17.04.26 | Sun Yat-Sen University | 36159817 | 75008934 |
| HLlonStri3 | Lonchura striata | White-rumped munia | society finch,Lonch | 40157 | Aves; Neognathae; Neo | GCA_046129695.1 | NCBI | bLonStr1.mat | Chromosome | 18.12.24 | Vertebrate Genomes Project | 29140630 | 73424396 |
| HLlonStr2 | Lonchura striata domestica | Bengalese finch | white-rumped muni | 299123 | Aves; Neognathae; Neo | GCA_005870125.1 | NCBI | lonStrDom2 | Chromosome | 05.06.19 | HHMI/UCSF | 100423 | 71975342 |
| HLlopCucu1 | Lophodytes cucullatus | Hooded merganser | Mergus cucullatus | 279951 | Aves; Neognathae; Gall | GCA_049176295.1 | NCBI | ASM4917629v1 | Scaffold | 29.03.25 | Iridian Genomes | 34452 | 75505413 |
| HLlopCris1 | Lophophanes cristatus | Crested tit | Haubenmeise,Paru | 156565 | Aves; Neognathae; Neo | GCA_045783515.1 | NCBI | ASM4578351v1 | Scaffold | 06.12.24 | Bird 10,000 Genomes (B10K | 164906 | 18951753 |
| HLlopRuf1 | Lophotis ruficrista | Red crested korhaan | Eupodotis ruficrista | 172689 | Aves; Neognathae; Neo | GCA_013396455.1 | NCBI | ASM1339645v1 | Scaffold | 10.07.20 | B10K Consortium | 57900 | 702395 |
| HLlopNyc1 | Lophura nycthemera | Silver pheasant | Phasianus nycthem | 9046 | Aves; Neognathae; Gall | GCA_021292215.1 | NCBI | ASM2129221v1 | Scaffold | 27.12.21 | Shaanxi Normal University | 6360312 | 6955689 |
| HLlopSwin1 | Lophura swinhoii | Swinhoes pheasant | Euplocamus swinho | 140446 | Aves; Neognathae; Gall | GCA_030408155.1 | NCBI | ASM3040815v1 | Chromosome | 05.07.23 | Shaanxi Normal University | 11027439 | 61385513 |
| HLlorGal1 | Loriculus galgulus | blue-crowned hanging parrot | | 60471 | Aves; Neognathae; Neo | GCA_046563285.1 | https://www.biorxiv.org/content/10.1101/2024.08.30.610474v1 | | | 27.10.20 | | 27690191 | 71382169 |
| HLlorGar1 | Lorius garrulus | chattering lory | | 13114 | Aves; Neognathae; Neo | GCA_010014925.1 | NCBI | ASM1001492v1 | Scaffold | 30.01.20 | IRIDIAN GENOMES | 122760 | 5420790 |
| HLloxCur1 | Loxia curvirostra | Fichtenkreuzschnabel,red crossbi | Loxia curvirostris | 64802 | Aves; Neognathae; Neo | GCA_013398455.1 | NCBI | ASM1339845v1 | Scaffold | 10.07.20 | B10K Consortium | 211346 | 3116274 |
| HLloxLeu1 | Loxia leucoptera | white-winged crossbill | | 96539 | Aves; Neognathae; Neo | GCA_013396895.1 | NCBI | ASM1339689v1 | Scaffold | 10.07.20 | B10K Consortium | 96290 | 614047 |
| HLloxCaer1 | Loxops caeruleirostris | Akekee | Chrysomitridops ca | 509921 | Aves; Neognathae; Neo | GCA_049724535.1 | NCBI | ASM4972453v1 | Scaffold | 16.04.25 | San Diego Zoo Wildlife Allian | 3773583 | 72176561 |
| HLlulArbo1A | Lullula arborea | Wood lark | Alauda arborea | 215315 | Aves; Neognathae; Neo | GCA_987195895.1 | NCBI | bLulArb1.hap1.1 | Chromosome | 02.08.26 | WELLCOME SANGER INST | 72862896 | 72862896 |
| HLlusLusc1 | Luscinia luscinia | Thrush nightingale | Motacilla luscinia | 391696 | Aves; Neognathae; Neo | GCA_034336685.1 | NCBI | ASM3433668v1 | Chromosome | 26.12.23 | Institute of Molecular Geneti | 18695389 | 62437632 |
| HLlusMega1 | Luscinia megarhynchos | Nightingale | | 383689 | Aves; Neognathae; Neo | GCA_034336665.1 | NCBI | ASM3433666v1 | Chromosome | 26.12.23 | Institute of Molecular Geneti | 13437235 | 61211992 |
| HLlycPyrObi2 | Lycocorax pyrrhopterus obiens | Obi paradise crow | Lycocorax obiensis | 2767082 | Aves; Neognathae; Neo | GCA_014706295.1 | NCBI | ASM1470629v1 | Scaffold | 23.09.20 | Uppsala University | 7380351 | 74168823 |
| HLlymMini1 | Lymnocryptes minimus | Jack snipe | Scolopax minima | 107379 | Aves; Neognathae; Neo | GCA_964304605.1 | NCBI | bLymMin2.1 | Chromosome | 06.11.24 | Genoscope | 22004483 | 33033172 |
| HLlyrTetr1 | Lyrurus tetrix | Black grouse | Tetrao tetrix | 1233216 | Aves; Neognathae; Gall | GCA_043882375.1 | NCBI | ASM4388237v1 | Scaffold | 25.10.24 | Bielefeld University | 164437 | 69550540 |
| HLmacNig1 | Machaerirhynchus nigripectus | Black breasted boatbill | Macheirhynchus nig | 1160894 | Aves; Neognathae; Neo | GCA_013397975.1 | NCBI | ASM1339797v1 | Scaffold | 10.07.20 | B10K Consortium | 76530 | 998129 |
| HLmacUnch1A | Macropygia unchall | Barred cuckoo-dove | Columba unchall | 1464014 | Aves; Neognathae; Neo | GCA_060134225.1 | NCBI | bMacUnc1.hap1 | Chromosome | 12.08.26 | Vertebrate Genomes Project | 7074353 | 78844162 |
| HLmalCya1 | Malurus cyaneus samueli | Superb fairywren | Amytornis cyaneus | 2593467 | Aves; Neognathae; Neo | GCA_009741485.1 | NCBI | mCya_1.0 | Chromosome | 12.12.19 | Australian National Universit | 210412 | 68113514 |
| HLmalEle1 | Malurus elegans | Red-winged fairywren | Amytornis elegans | 720584 | Aves; Neognathae; Neo | GCA_013397995.1 | NCBI | ASM1339799v1 | Scaffold | 10.07.20 | B10K Consortium | 74070 | 458136 |
| HLmanCan1 | Manacus candei | White-collared manakin | Pipra candei | 415023 | Aves; Neognathae; Neo | GCF_025592945.1 | NCBI | ASM2559294v1 | Contig | 05.10.22 | Smithsonian Institution Natio | 15991245 | 15991245 |
| HLmanVit1 | Manacus vitellinus | golden-collared manakin | | 328815 | Aves; Neognathae; Neo | GCA_001715985.3 | NCBI | ASM171598v3 | Scaffold | 03.07.19 | Smithsonian Institution Natio | 290580 | 17883582 |
| HLmanMela1 | Manorina melanocephala | Noisy miner | Gracula melanocep | 44314 | Aves; Neognathae; Neo | GCA_060511745.1 | NCBI | Mmel_HiC_v3.0 | Chromosome | 27.08.26 | Harvard University | 22375203 | 74247014 |
| HLmarFalc1 | Mareca falcata | Falcated duck | Anas falcata | 75844 | Aves; Neognathae; Gall | GCA_053567875.1 | NCBI | SKLAFABB.AnasFal1.0 | Chromosome | 18.11.25 | China Agricultural University | 41080195 | 76775030 |
| HLmarPene1A | Mareca penelope | Eurasian wigeon | Anas penelope,Eur | 8838 | Aves; Neognathae; Gall | GCA_988323955.1 | NCBI | bMarPen1.hap1.1 | Chromosome | 04.10.26 | WELLCOME SANGER INST | 25724000 | 79124010 |

### Supplementary Table 8: Bird genomes aligned to the zebra finch T2T assembly.

The reference species is in bold.

| Assembly name | Species | Common name | Other species names | Species Taxonomy ID | Taxonomic Lineage | NCBI accession | Source of assembly | NCBI assembly name | NCBI assembly status | Submission date | Submitter organization | contig N50 (bp) | scaffold N50 (bp) |
|---|---|---|---|---|---|---|---|---|---|---|---|---|---|
| HLmarStre1A | Mareca strepera | Gadwall | Anas strepera,Cha | 75861 | Aves; Neognathae; Gall | GCA_965278785.1 | NCBI | bMarStr1.hap1.1 | Chromosome | 10.05.25 | WELLCOME SANGER INST | 2097805 | 66097916 |
| HLmegAnt1 | Megadyptes antipodes antipod | Yellow-eyed penguin | | 2517240 | Aves; Neognathae; Neo | GCA_010078485.1 | NCBI | BGI_Mant.V1 | Scaffold | 31.01.20 | BGI-Shenzhen | 89505 | 23315117 |
| HLmelPhae1 | Melamprosops phaeosoma | Poouli | | 385245 | Aves; Neognathae; Neo | GCA_049724495.1 | NCBI | ASM4972449v1 | Scaffold | 16.04.25 | San Diego Zoo Wildlife Allian | 13224848 | 72985942 |
| HLmelAur1 | Melanerpes aurifrons | Golden-fronted woodpecker | | 371916 | Aves; Neognathae; Neo | GCA_011125475.1 | NCBI | OU_Melaur_1 | Contig | 17.03.20 | University of Oklahoma | 16045987 | 16045987 |
| HLmelFor1 | Melanerpes formicivorus | Acorn woodpecker | Picus formicivorus | 211600 | Aves; Neognathae; Neo | GCF_026170545.1 | NCBI | bMelFor1.0.p_v2 | Scaffold | 14.11.22 | UCLA | 1471937 | 12675290 |
| HLmelVer1 | Melanocharis versteri | Fan-tailed berrypecker | | 254552 | Aves; Neognathae; Neo | GCA_013397845.1 | NCBI | ASM1339784v1 | Scaffold | 10.07.20 | B10K Consortium | 103752 | 854663 |
| HLmelGal6 | Meleagris gallopavo | turkey | wild turkey,common | 9103 | Aves; Neognathae; Gall | GCA_905368555.1 | NCBI | MGAL_WU_HG_1.0 | Chromosome | 26.03.21 | Plant Sciences | 26554504 | 70339173 |
| HLmelGall7 | Meleagris gallopavo | Turkey | wild turkey,common | 9103 | Aves; Neognathae; Gall | GCF_905368555.1 | NCBI | MGAL_WU_HG_1.1 | Chromosome | 18.05.26 | animal breeding and genom | 26554504 | 70339173 |
| HLmelTorq1 | Melidectes torquatus | Ornate melidectes | | 266318 | Aves; Neognathae; Neo | GCA_965196965.1 | NCBI | bMelToq | Scaffold | 09.03.25 | Swedish Museum of Natural | 13580513 | 71328442 |
| HLmelUnd2 | Melopsittacus undulatus | budgerigar | | 13146 | Aves; Neognathae; Neo | GCA_012275295.1 | NCBI | bMelUnd1.mat.Z | Chromosome | 13.04.20 | Vertebrate Genomes Project | 16636420 | 104092594 |
| HLmelGeo1 | Melospiza georgiana | swamp sparrow | Fringilla georgiana | 44398 | Aves; Neognathae; Neo | GCF_028018845.1 | NCBI | bMelGeo1.pri | Chromosome | 31.01.23 | Vertebrate Genomes Project | 10446106 | 74254230 |
| HLmelMel1 | Melospiza melodia | song sparrow | Melospiza fasciata, | 44397 | Aves; Neognathae; Neo | GCA_013398205.1 | NCBI | ASM1339820v1 | Scaffold | 10.07.20 | B10K Consortium | 181098 | 9239070 |
| HLmelMeloMel2 | Melospiza melodia melodia | Song sparrow | Zonotrichia melodia | 1914991 | Aves; Neognathae; Neo | GCF_035770615.1 | NCBI | bMelMel2.pri | Chromosome | 24.01.24 | Vertebrate Genomes Project | 19453098 | 77460261 |
| HLmelCri1 | Melozone crissalis | California towhee | Aimophila crissalis, | 40204 | Aves; Neognathae; Neo | GCF_028551555.1 | NCBI | PUWL_Pcris_2 | Contig | 08.02.23 | Purdue University | 22266903 | 22266903 |
| HLmenNov1 | Menura novaehollandiae | superb lyrebird | Menura superba,M | 47692 | Aves; Neognathae; Neo | GCA_013396355.1 | NCBI | ASM1339635v1 | Scaffold | 10.07.20 | B10K Consortium | 85461 | 2360993 |
| HLmerAlbe1 | Mergellus albellus | Smew | Zwergsaeger,Merg | 107026 | Aves; Neognathae; Gall | GCA_051254355.1 | NCBI | ASM5125435v1 | Scaffold | 09.07.25 | Iridian Genomes | 9076 | 38391571 |
| HLmerAlbe2A | Mergellus albellus | Smew | Mergus albellus,Zw | 107026 | Aves; Neognathae; Gall | GCA_971847395.1 | NCBI | bMerAlb1.hap1.1 | Chromosome | 13.09.25 | WELLCOME SANGER INST | 2393000 | 77103717 |
| HLmerOcto1A | Mergus octosetaceus | Brazilian merganser | | 1570318 | Aves; Neognathae; Gall | GCA_036873955.1 | NCBI | bMerOct1.hap1 | Chromosome | 26.02.24 | Vertebrate Genomes Project | 10800487 | 83836255 |
| HLmerSerr1A | Mergus serrator | Red-breasted merganser | | 8879 | Aves; Neognathae; Gall | GCA_977964035.1 | NCBI | bMerSer1.hap1.1 | Chromosome | 01.02.26 | WELLCOME SANGER INST | 2748324 | 65261140 |
| HLmerApia1 | Merops apiaster | European bee-eater | | 265611 | Aves; Neognathae; Neo | GCA_045783135.1 | NCBI | ASM4578313v1 | Scaffold | 06.12.24 | Bird 10,000 Genomes (B10K | 130845 | 10431334 |
| HLmerNub1 | Merops nubicus | carmine bee-eater | | 57421 | Aves; Neognathae; Neo | GCA_009819595.1 | NCBI | bMerNub1.pri | Chromosome | 31.12.19 | Vertebrate Genomes Project | 12372304 | 49132790 |
| HLmesCay1 | Mesembrinibis cayennensis | Green ibis | | 1118748 | Aves; Neognathae; Neo | GCA_013399675.1 | NCBI | ASM1339967v1 | Scaffold | 10.07.20 | B10K Consortium | 85098 | 482795 |
| mesUni1 | Mesitornis unicolor | brown roatelo | | 54374 | Aves; Neognathae; Neo | GCF_000695765.1 | NCBI | ASM69576v1 | Scaffold | 02.06.14 | BGI | 22740 | 47102 |
| HLmioMac1 | Mionectes macconnelli | McConnells flycatcher | Mionectes maccon | 254557 | Aves; Neognathae; Neo | GCA_013397495.1 | NCBI | ASM1339749v1 | Scaffold | 10.07.20 | B10K Consortium | 72805 | 1646422 |
| HLmixGul1 | Mixornis gularis | Striped tit-babbler | Macronous gularis, | 1948886 | Aves; Neognathae; Neo | GCA_003546035.1 | NCBI | ASM354603v1 | Scaffold | 11.09.18 | National University of Singap | 71550 | 2810030 |
| HLmohOch1 | Mohoua ochrocephala | Yellowhead | | 874463 | Aves; Neognathae; Neo | GCA_013398855.1 | NCBI | ASM1339885v1 | Scaffold | 10.07.20 | B10K Consortium | 54215 | 206785 |
| HLmolAen1 | Molothrus aeneus | Bronzed cowbird | | 84833 | Aves; Neognathae; Neo | GCA_037042795.1 | NCBI | BPBGC_Maene_1.0 | Chromosome | 07.03.24 | Brood Parasitic Bird Genome | 25845000 | 70606200 |
| HLmolAte1 | Molothrus ater | Brown headed cowbird | | 84834 | Aves; Neognathae; Neo | GCA_012460135.1 | NCBI | BPBGC_Mater_1.0 | Chromosome | 20.04.20 | Brood Parasitic Bird Genome | 13273966 | 52124711 |
| HLmolAte3 | Molothrus ater | brown-headed cowbird | Oriolus ater | 84834 | Aves; Neognathae; Neo | GCA_012460135.3 | NCBI | BPBGC_Mater_1.1 | Chromosome | 11.10.22 | Brood Parasitic Bird Genome | 13273966 | 70107701 |
| HLmolAter4A | Molothrus ater | Brown-headed cowbird | Oriolus ater | 84834 | Aves; Neognathae; Neo | GCA_057560355.1 | NCBI | bMolAte1.hap1 | Chromosome | 15.05.26 | Vertebrate Genomes Project | 18290873 | 63046713 |
| HLmonCastObs1 | Monarcha castaneiventris obsc | Makira monarch | | 1780129 | Aves; Neognathae; Neo | GCA_026261815.1 | NCBI | Monaracha_assembly_V1 | Scaffold | 21.11.22 | Cornell University | 18573903 | 20161131 |
| HLmonAda1 | Montifringilla adamsi | black-winged snowfinch | | 356906 | Aves; Neognathae; Neo | GCA_017590115.1 | NCBI | ASM1759011v1 | Scaffold | 26.03.21 | Institute of Zoology, Chinese | 466425 | 10057884 |
| HLmorGuia1 | Morphnus guianensis | Crested eagle | Falco guianensis | 252789 | Aves; Neognathae; Neo | GCA_045345515.1 | NCBI | bMorGui1 haplotype 2 | Chromosome | 02.12.24 | Instituto Tecnologico Vale | 26372894 | 61450600 |
| HLmorBass1B | Morus bassanus | Northern gannet | Pelecanus bassanu | 37578 | Aves; Neognathae; Neo | GCA_031468815.1 | NCBI | bMorBas2.hap2 | Chromosome | 15.09.23 | Vertebrate Genomes Project | 10178591 | 85624757 |
| HLmotAlbAlb2 | Motacilla alba alba | white wagtail | Bachstelze | 1094192 | Aves; Neognathae; Neo | GCA_015832195.1 | NCBI | Motacilla_alba_V1.0_pri | Chromosome | 08.12.20 | Uppsala University | 8515530 | 72386170 |
| HLmotCine1A | Motacilla cinerea | Grey wagtail | | 56325 | Aves; Neognathae; Neo | GCA_987196015.1 | NCBI | bMotCin1.hap1.1 | Chromosome | 03.09.26 | WELLCOME SANGER INST | 38625624 | 74311177 |
| HLmotCitr1 | Motacilla citreola | Citrine wagtail | | 179817 | Aves; Neognathae; Neo | GCA_045787205.1 | NCBI | ASM4578720v1 | Scaffold | 06.12.24 | Bird 10,000 Genomes (B10K | 174891 | 23307826 |
| HLmotFlav1A | Motacilla flava | Western Yellow Wagtail | | 180448 | Aves; Neognathae; Neo | GCA_987196375.1 | NCBI | bMotFla1.hap1.1 | Chromosome | 02.09.26 | WELLCOME SANGER INST | 51352781 | 73327407 |
| HLmotTsc1 | Motacilla tschutschensis | eastern yellow wagtail | Motacilla flava tsch | 662061 | Aves; Neognathae; Neo | GCA_018904545.1 | NCBI | ASM1890454v1 | Scaffold | 16.06.21 | University of Colorado | 98155 | 5483466 |
| HLmusStri2A | Muscicapa striata | Spotted flycatcher | Motacilla striata | 1293958 | Aves; Neognathae; Neo | GCA_988136345.1 | NCBI | bMusSti1.hap1.1 | Chromosome | 09.09.26 | WELLCOME SANGER INST | 10566087 | 44684014 |
| HLmusStriStr1 | Muscicapa striata striata | Spotted flycatcher | Motacilla striata,Mo | 1471808 | Aves; Neognathae; Neo | GCA_030060385.1 | NCBI | ASM3006038v1 | Contig | 22.05.23 | Museum national d'Histoire n | 3249550 | 3249550 |
| HLmycAmer1 | Mycteria americana | Wood stork | | 33587 | Aves; Neognathae; Neo | GCF_035582795.1 | NCBI | USCA_MyAme_1.0 | Chromosome | 12.01.24 | University of South Carolina | 36845572 | 80020930 |
| HLmyiHeb1 | Myiagra hebetior | Mussau flycatcher | | 381031 | Aves; Neognathae; Neo | GCA_013397015.1 | NCBI | ASM1339701v1 | Scaffold | 10.07.20 | B10K Consortium | 66181 | 831089 |
| HLmyiOrna1A | Myioborus ornatus | Golden-fronted whitestart | Setophaga ornata | 328440 | Aves; Neognathae; Neo | GCA_057814835.1 | NCBI | bMyiOra2.hap1 | Chromosome | 01.06.26 | Vertebrate Genomes Project | 32393182 | 73508879 |
| HLmyiMon2 | Myiopsitta monachus | monk parakeet | Myiopsitta monacha | 176066 | Aves; Neognathae; Neo | GCA_017639245.1 | NCBI | MMon_1.0 | Chromosome | 30.03.21 | University of Vienna | 22647286 | 75716676 |
| HLmyzCard1 | Myzomela cardinalis | Cardinal Myzomela | Certhia cardinalis | 265620 | Aves; Neognathae; Neo | GCA_051294465.1 | NCBI | MyzoCard1.0.pri | Chromosome | 10.07.25 | University of Rochester | 19065458 | 72951082 |
| HLmyzTris1 | Myzomela tristrami | Sooty myzomela | | 1786045 | Aves; Neognathae; Neo | GCA_051294455.1 | NCBI | MyzoTris1.0.pri | Chromosome | 10.07.25 | University of Rochester | 29690660 | 74714370 |
| HLnanAur1 | Nannopterum auritus | double-crested cormorant | Phalacrocorax aurit | 56069 | Aves; Neognathae; Neo | GCA_002173455.1 | NCBI | ASM217345v1 | Scaffold | 06.06.17 | UCLA | 97559 | 1990987 |
| HLnanHar1 | Nannopterum harrisi | Galapagos flightless cormorant | Phalacrocorax harr | 473964 | Aves; Neognathae; Neo | GCA_002173475.1 | NCBI | Pharrisi_ref_V1 | Scaffold | 06.06.17 | UCLA | 100243 | 4648443 |
| HLnecMona1 | Necrosyrtes monachus | Hooded vulture | Neophron monachu | 30399 | Aves; Neognathae; Neo | GCA_037953605.1 | NCBI | ASM3795360v1 | Scaffold | 03.04.24 | Wageningen University and | 25204291 | 27959869 |
| HLneoGeo1 | Neomorphus geoffroyi | Rufous vented ground cuckoo | Coccyzus geoffroyi | 78208 | Aves; Neognathae; Neo | GCA_033558235.1 | NCBI, Harvard | | | 11.05.23 | | 23989336 | 23989336 |
| HLneoChr1 | Neopelma chrysocephalum | saffron-crested tyrant-manakin | | 114329 | Aves; Neognathae; Neo | GCA_003984885.2 | NCBI | ASM398488v2 | Scaffold | 28.12.18 | Smithsonian Institution | 237029 | 10517223 |
| HLneoChry1 | Neophema chrysogaster | Orange-bellied parrot | Psittacus chrysoga | 678581 | Aves; Neognathae; Neo | GCA_047054915.1 | NCBI | bNeochry1.pri.20230906 | Scaffold | 23.01.25 | The University of Sydney | 7607663 | 104053508 |
| HLneoCin1 | Neopipo cinnamomea | Cinnamon manakin | | 456388 | Aves; Neognathae; Neo | GCA_013397415.1 | NCBI | ASM1339741v1 | Scaffold | 10.07.20 | B10K Consortium | 43146 | 485965 |
| HLneoBou1 | Neopsephotus bourkii | Bourkes parrot | Neophema bourkii, | 309878 | Aves; Neognathae; Neo | GCF_033783945.1 | NCBI | CSIRO-AGI_Nbou_v1 | Scaffold | 17.11.23 | CSIRO Applied Genomics In | 4340454 | 4953402 |
| HLnesMay1 | Nesoenas mayeri | Pink pigeon | Streptopelia mayer | 187126 | Aves; Neognathae; Neo | GCA_963082525.1 | NCBI | bNesMay2.1 | Chromosome | 09.08.23 | WELLCOME SANGER INST | 4840756 | 78184682 |
| HLnesPict1 | Nesoenas picturatus | Madagascar turtle-dove | Columba picturata, | 2953424 | Aves; Neognathae; Neo | GCA_053455885.1 | NCBI | ASM5345588v1 | Contig | 13.11.25 | MNHN | 33114301 | 33114301 |
| HLnesAcu1 | Nesospiza acunhae | Inaccessible Island finch | | 381881 | Aves; Neognathae; Neo | GCA_013398715.1 | NCBI | ASM1339871v1 | Scaffold | 10.07.20 | B10K Consortium | 38571 | 1027905 |
| HLnesNot1 | Nestor notabilis | Kea | Nestor notabilis not | 176057 | Aves; Neognathae; Neo | GCA_000696875.1 | NCBI | ASM69687v1 | Scaffold | 05.06.14 | BGI | 26546 | 61475 |

### Supplementary Table 8: Bird genomes aligned to the zebra finch T2T assembly.

The reference species is in bold.

| Assembly name | Species | Common name | Other species names | Species Taxonomy ID | Taxonomic Lineage | NCBI accession | Source of assembly | NCBI assembly name | NCBI assembly status | Submission date | Submitter organization | contig N50 (bp) | scaffold N50 (bp) |
|---|---|---|---|---|---|---|---|---|---|---|---|---|---|
| HLnetEryt1 | Netta erythrophthalma | Southern pochard | Anas erythrophthal | 658921 | Aves; Neognathae; Gall | GCA_057588075.1 | NCBI | ASM5758807v1 | Scaffold | 16.05.26 | Iridian Genomes | 1461 | 87474930 |
| HLnetPepo1 | Netta peposaca | Rosy-billed pochard | Anas peposaca | 541013 | Aves; Neognathae; Gall | GCA_051419195.1 | NCBI | ASM5141919v1 | Scaffold | 20.07.25 | Iridian Genomes | 15217 | 75817134 |
| HLnetRuf1 | Netta rufina | Red-crested pochard | Anas rufina | 30387 | Aves; Neognathae; Gall | GCA_964035555.1 | NCBI | bNetRuf1.1 | Chromosome | 29.04.24 | WELLCOME SANGER INST | 3347974 | 77261329 |
| HLnetAur1 | Nettapus auritus | African pygmy goose | | 658922 | Aves; Neognathae; Gall | GCA_011076525.1 | NCBI | BPBGC_Naur_1.0 | Chromosome | 10.03.20 | Brood Parasitic Bird Genom | 105147 | 26011715 |
| HLnicChl1 | Nicator chloris | Western nicator | | 237433 | Aves; Neognathae; Neo | GCA_013400495.1 | NCBI | ASM1340049v1 | Scaffold | 10.07.20 | B10K Consortium | 56498 | 99492 |
| nipNip1 | Nipponia nippon | crested ibis | Ibis nippon | 128390 | Aves; Neognathae; Neo | GCF_000708225.1 | NCBI | ASM70822v1 | Scaffold | 16.06.14 | College of Medicine and For | 29116 | 5211696 |
| HLnisNip1 | Nisaetus nipalensis | mountain hawk-eagle | Spizaetus nipalens | 214438 | Aves; Neognathae; Neo | GCA_012487455.1 | NCBI | Nnipalensis_1.0 | Scaffold | 08.04.20 | Environmental Genomics Of | 56477 | 116003 |
| HLnotJul1 | Nothocercus julius | Tawny breasted tinamou | | 2585813 | Aves; Palaeognathae; T | GCA_013398735.1 | NCBI | ASM1339873v1 | Scaffold | 10.07.20 | B10K Consortium | 37646 | 4059565 |
| HLnotNig1 | Nothocercus nigrocapillus | Hooded tinamou | | 1977171 | Aves; Palaeognathae; T | GCA_013398345.1 | NCBI | ASM1339834v1 | Scaffold | 10.07.20 | B10K Consortium | 31010 | 2648942 |
| HLnotOrn1 | Nothoprocta ornata | Ornate tinamou | | 83376 | Aves; Palaeognathae; T | GCA_013398335.1 | NCBI | ASM1339833v1 | Scaffold | 10.07.20 | B10K Consortium | 47308 | 3788443 |
| HLnotPen1 | Nothoprocta pentlandii | Andean tinamou | | 2585814 | Aves; Palaeognathae; T | GCA_013398315.1 | NCBI | ASM1339831v1 | Scaffold | 10.07.20 | B10K Consortium | 45203 | 1104275 |
| HLnotPer1 | Nothoprocta perdicaria | Chilean tinamou | | 30464 | Aves; Palaeognathae; T | GCA_003342845.1 | NCBI | notPer1 | Scaffold | 26.07.18 | Harvard University | 95599 | 3369196 |
| HLnotMacu1 | Nothura maculosa | Spotted nothura | Tinamus maculosus | 555279 | Aves; Palaeognathae; T | GCA_032353885.1 | NCBI | ASM3235388v1 | Scaffold | 04.10.23 | Iridian Genomes | 10868 | 2524321 |
| HLnotCin1 | Notiomystis cincta | Stitchbird | | 366454 | Aves; Neognathae; Neo | GCA_013398075.1 | NCBI | ASM1339807v1 | Scaffold | 10.07.20 | B10K Consortium | 50117 | 154199 |
| HLnumArq1A | Numenius arquata | Eurasian curlew | Scolopax arquata | 31919 | Aves; Neognathae; Neo | GCA_964106895.1 | NCBI | bNumArq3.hap1.1 | Chromosome | 06.06.24 | WELLCOME SANGER INST | 2605715 | 63363742 |
| HLnumMel2 | Numida meleagris | helmeted guineafowl | | 8996 | Aves; Neognathae; Gall | GCA_014595935.1 | NCBI | HGFv1 | Scaffold | 15.09.20 | Kunming Institute of Zoology | 14170429 | 98083000 |
| HLnycBra1 | Nyctibius bracteatus | Rufous potoo | Phyllaemulor bracte | 48426 | Aves; Neognathae; Neo | GCA_013396595.1 | NCBI | ASM1339659v1 | Scaffold | 10.07.20 | B10K Consortium | 33238 | 380686 |
| HLnycGra1 | Nyctibius grandis | Great potoo | | 48427 | Aves; Neognathae; Neo | GCA_013368605.1 | NCBI | bNycGra1.pri | Chromosome | 23.06.20 | Vertebrate Genomes Project | 23231768 | 92359233 |
| HLnycNyc1 | Nycticorax nycticorax | black-crowned night-heron | Ardea nycticorax | 8901 | Aves; Neognathae; Neo | GCA_023375905.1 | NCBI | ASM2337590v1 | Scaffold | 16.05.22 | Xiamen University | 73971 | 3016563 |
| HLnycSem1 | Nycticryphes semicollaris | South American painted-snipe | Rostratula semicoll | 227226 | Aves; Neognathae; Neo | GCA_013400055.1 | NCBI | ASM1340005v1 | Scaffold | 10.07.20 | B10K Consortium | 74117 | 702727 |
| HLnycLeu1 | Nyctiprogne leucopyga | Band-tailed nighthawk | | 382315 | Aves; Neognathae; Neo | GCA_013399395.1 | NCBI | ASM1339939v1 | Scaffold | 10.07.20 | B10K Consortium | 28894 | 190423 |
| HLoceOce1 | Oceanites oceanicus | Wilsons storm-petrel | Procellaria oceanic | 79653 | Aves; Neognathae; Neo | GCA_013396615.1 | NCBI | ASM1339661v1 | Scaffold | 10.07.20 | B10K Consortium | 28090 | 406319 |
| HLodoGuj1 | Odontophorus gujanensis | marbled wood quail | Tetrao gujanensis | 886794 | Aves; Neognathae; Gall | GCA_013399175.1 | NCBI | ASM1339917v1 | Scaffold | 10.07.20 | B10K Consortium | 74578 | 343789 |
| HLoenCape1A | Oena capensis | Namaqua dove | Columba capensis | 115679 | Aves; Neognathae; Neo | GCA_059802365.1 | NCBI | bOenCap1.hap1 | Chromosome | 04.08.26 | Vertebrate Genomes Project | 23694818 | 45361594 |
| HLoenMel1 | Oenanthe melanoleuca | eastern black-eared wheatear | Muscicapa melanol | 2939378 | Aves; Neognathae; Neo | GCF_029582105.1 | NCBI | OMel1.0 | Chromosome | 06.04.23 | Swiss Ornithological Institute | 7795761 | 69618406 |
| HLoenOen1 | Oenanthe oenanthe | Northern wheatear | | 279966 | Aves; Neognathae; Neo | GCA_013399995.1 | NCBI | ASM1339999v1 | Scaffold | 10.07.20 | B10K Consortium | 44998 | 507914 |
| HLoenOena2A | Oenanthe oenanthe | Northern wheatear | Motacilla oenanthe | 279966 | Aves; Neognathae; Neo | GCA_987359165.1 | NCBI | bOenOen1.hap1.1 | Chromosome | 08.09.26 | WELLCOME SANGER INST | 43191474 | 71826620 |
| HLonyCor1 | Onychorhynchus coronatus | Tropical royal flycatcher | | 360224 | Aves; Neognathae; Neo | GCA_013397825.1 | NCBI | ASM1339782v1 | Scaffold | 10.07.20 | B10K Consortium | 96253 | 2999088 |
| HLonyTac1 | Onychostruthus taczanowskii | white-rumped snowfinch | Montifringilla taczan | 356909 | Aves; Neognathae; Neo | GCF_017590055.1 | NCBI | ASM1759005v1 | Scaffold | 26.03.21 | Institute of Zoology, Chinese | 867338 | 9074114 |
| HLopiHoaz2A | Opisthocomus hoazin | Hoatzin | Opisthocomus hoaz | 30419 | Aves; Neognathae; Neo | GCA_030867145.1 | NCBI | bOpiHoa1.hap1 | Chromosome | 24.08.23 | Vertebrate Genomes Project | 14274197 | 80946297 |
| opiHoa1 | Opisthocomus hoazin | hoatzin | Opisthocomus hoaz | 30419 | Aves; Neognathae; Neo | GCF_000692075.1 | NCBI | ASM69207v1 | Scaffold | 19.05.14 | BGI | 28179 | 2937227 |
| HLoreArf1 | Oreocharis arfaki | tit berrypecker | | 979223 | Aves; Neognathae; Neo | GCA_013398015.1 | NCBI | ASM1339801v1 | Scaffold | 10.07.20 | B10K Consortium | 109596 | 636482 |
| HLoreBair1 | Oreomystis bairdi | Kauai creeper | Oreomyza bairdi,O | 64806 | Aves; Neognathae; Neo | GCA_049724575.1 | NCBI | ASM4972457v1 | Scaffold | 16.04.25 | San Diego Zoo Wildlife Allian | 11642057 | 67255391 |
| HLorePict1A | Oreortyx pictus | Mountain quail | Ortyx picta | 9029 | Aves; Neognathae; Gall | GCA_036925125.1 | NCBI | bOrePic1.0.hap1 | Scaffold | 01.03.24 | UCLA | 10592639 | 58864636 |
| HLoreMel1 | Oreotrochilus melanogaster | black-breasted hillstar | | 689266 | Aves; Neognathae; Neo | GCA_013400995.1 | NCBI | | | 27.01.18 | | 6248 | 163435 |
| HLoriSol1 | Origma solitaria | Rockwarbler | | 720586 | Aves; Neognathae; Neo | GCA_013397895.1 | NCBI | ASM1339789v1 | Scaffold | 10.07.20 | B10K Consortium | 99117 | 1255867 |
| HLoriOri1 | Oriolus oriolus | Eurasian golden-oriole | Eurasian golden or | 181099 | Aves; Neognathae; Neo | GCA_013400235.1 | NCBI | ASM1340023v1 | Scaffold | 10.07.20 | B10K Consortium | 97892 | 716337 |
| HLortSpa1 | Orthonyx spaldingii | northern chowchilla | Spalding's logrunne | 38397 | Aves; Neognathae; Neo | GCA_013397795.1 | NCBI | ASM1339779v1 | Scaffold | 10.07.20 | B10K Consortium | 81405 | 1302835 |
| HLotiTar1 | Otis tarda | Great bustard | | 73107 | Aves; Neognathae; Neo | GCA_026413225.1 | NCBI | OTswu | Chromosome | 27.11.22 | Southwest University | 40962436 | 82831862 |
| HLotiTard2A | Otis tarda | Great bustard | | 73107 | Aves; Neognathae; Neo | GCA_987201465.1 | NCBI | bOtiTar7.hap1.1 | Chromosome | 08.09.26 | WELLCOME SANGER INST | 4380269 | 83380319 |
| HLotuSun1 | Otus sunia | Oriental scops-owl | | 257818 | Aves; Neognathae; Neo | GCA_010365825.1 | NCBI | OtuSun1.0 | Scaffold | 04.02.20 | GEROMICS | 52366 | 18540887 |
| HLoxyCri1 | Oxyruncus cristatus | sharpbill | Oxyruncus cristata | 114331 | Aves; Neognathae; Neo | GCA_013399855.1 | NCBI | ASM1339985v1 | Scaffold | 10.07.20 | B10K Consortium | 75750 | 1139285 |
| HLoxyJam1 | Oxyura jamaicensis | ruddy duck | | 8884 | Aves; Neognathae; Gall | GCA_011077185.1 | NCBI | BPBGC_Ojam_1.0 | Chromosome | 10.03.20 | Brood Parasitic Bird Genom | 128592 | 36145614 |
| HLpacPhi1 | Pachycephala philippinensis | yellow-belllied whistler | | 449367 | Aves; Neognathae; Neo | GCA_013397055.1 | NCBI | ASM1339705v1 | Scaffold | 10.07.20 | B10K Consortium | 60658 | 492780 |
| HLpacMin1 | Pachyramphus minor | Pink-throated becard | | 369605 | Aves; Neognathae; Neo | GCA_013397135.1 | NCBI | ASM1339713v1 | Scaffold | 10.07.20 | B10K Consortium | 89585 | 564837 |
| HLpagEbur1 | Pagophila eburnea | Ivory gull | Larus eburneus | 126721 | Aves; Neognathae; Neo | GCA_045787705.1 | NCBI | ASM4578770v1 | Scaffold | 06.12.24 | Bird 10,000 Genomes (B10K | 228416 | 28389110 |
| HLpamSanc1A | Pampusana sanctaecrucis | Santa Cruz ground dove | Gallicolumba sanct | 2953435 | Aves; Neognathae; Neo | GCA_059801495.1 | NCBI | bPamSan1.hap1 | Chromosome | 04.08.26 | Vertebrate Genomes Project | 14253908 | 79402970 |
| HLpanHali1 | Pandion haliaetus | Osprey | Falco halioetus | 56262 | Aves; Neognathae; Neo | GCA_013401275.1 | NCBI | ASM1340127v1 | Scaffold | 10.07.20 | B10K Consortium | 23447 | 104045 |
| HLpanBiar1 | Panurus biarmicus | Bearded reedling | Parus biarmicus | 181101 | Aves; Neognathae; Neo | GCA_013398035.1 | NCBI | ASM1339803v1 | Scaffold | 10.07.20 | B10K Consortium | 18922 | 121818 |
| HLparUnic1 | Parabuteo unicinctus | Harris hawk | Falco unicinctus,Pa | 223492 | Aves; Neognathae; Neo | GCA_025311615.1 | NCBI | ASM2531161v1 | Scaffold | 20.09.22 | Iridian Genomes | 1227 | 34879618 |
| HLparRag1 | Paradisaea raggiana | Raggiana bird of paradise | | 36268 | Aves; Neognathae; Neo | GCA_003713265.1 | NCBI | ParRag_1.0 | Scaffold | 06.11.18 | University of Vienna | 96622 | 882045 |
| HLparRub1 | Paradisaea rubra | red bird of paradise | | 39963 | Aves; Neognathae; Neo | GCA_003713215.1 | NCBI | ParRub_1.0 | Scaffold | 06.11.18 | University of Vienna | 415330 | 3264865 |
| HLparWeb1 | Paradoxornis webbianus | crow tit | vinous-throated par | 337173 | Aves; Neognathae; Neo | GCA_013397395.1 | NCBI | ASM1339739v1 | Scaffold | 10.07.20 | B10K Consortium | 78603 | 970774 |
| HLparPun1 | Pardalotus punctatus | spotted pardalote | | 254575 | Aves; Neognathae; Neo | GCA_013400915.1 | NCBI | ASM1340091v1 | Scaffold | 10.07.20 | B10K Consortium | 83169 | 306807 |
| HLparLaw1 | Parotia lawesii | Lawess parotia | | 39961 | Aves; Neognathae; Neo | GCA_003713295.1 | NCBI | ParLaw_1.0 | Scaffold | 06.11.18 | University of Vienna | 432029 | 3066654 |
| HLparMaj1 | Parus major | Great Tit | Kohlmeise | 9157 | Aves; Neognathae; Neo | GCA_001522545.3 | NCBI | Parus_major1.1 | Chromosome | 15.01.19 | Animal Breeding and Genom | 148693 | 71365269 |
| HLpasDom1 | Passer domesticus | House sparrow | Haussperling | 48849 | Aves; Neognathae; Neo | GCA_001700915.1 | NCBI | Passer_domesticus-1.0 | Chromosome | 31.08.16 | Sparrow Genome Consortiu | 51426 | 6373860 |
| HLpasDom2 | Passer domesticus | House sparrow | Fringilla domestica | 48849 | Aves; Neognathae; Neo | GCF_036417665.1 | NCBI | bPasDom1.hap1 | Chromosome | 07.02.24 | Vertebrate Genomes Project | 20590000 | 83066519 |
| HLpasMon1 | Passer montanus | Eurasian tree sparrow | tree sparrow | 9160 | Aves; Neognathae; Neo | GCA_014805655.1 | NCBI | ASM1480565v1 | Scaffold | 30.09.20 | Institute of Zoology, Chinese | 1083540 | 11160574 |

### Supplementary Table 8: Bird genomes aligned to the zebra finch T2T assembly.

The reference species is in bold.

| Assembly name | Species | Common name | Other species names | Species Taxonomy ID | Taxonomic Lineage | NCBI accession | Source of assembly | NCBI assembly name | NCBI assembly status | Submission date | Submitter organization | contig N50 (bp) | scaffold N50 (bp) |
|---|---|---|---|---|---|---|---|---|---|---|---|---|---|
| HLpasSand2 | Passerculus sandwichensis | Savannah sparrow | Ammodramus sand | 161624 | Aves; Neognathae; Neo | GCA_031885435.1 | NCBI | bPasSan2.pri | Chromosome | 25.09.23 | Vertebrate Genomes Project | 19816254 | 64395891 |
| HLpasSanAla1 | Passerculus sandwichensis ala | Savannah sparrow | Grasammer,Ammo | 2916761 | Aves; Neognathae; Neo | GCA_022577445.1 | NCBI | bPasSan1.0.p | Scaffold | 15.03.22 | UCLA | 5981027 | 18220233 |
| HLpasAmo1 | Passerina amoena | Lazuli bunting | | 142471 | Aves; Neognathae; Neo | GCA_013401095.1 | NCBI | ASM1340109v1 | Scaffold | 10.07.20 | B10K Consortium | 54910 | 646716 |
| HLpasRose1 | Pastor roseus | Rosy starling | Sturnus roseus,Stu | 451427 | Aves; Neognathae; Neo | GCA_045787025.1 | NCBI | ASM4578702v1 | Scaffold | 06.12.24 | Bird 10,000 Genomes (B10K | 147454 | 17908476 |
| HLpatCaye1A | Patagioenas cayennensis | Pale-vented pigeon | | 372332 | Aves; Neognathae; Neo | GCA_058972185.1 | NCBI | bPatCay1.hap1 | Chromosome | 06.07.26 | Vertebrate Genomes Project | 24358332 | 79553778 |
| HLpatFas2 | Patagioenas fasciata | Band-tailed pigeon | Columba fasciata | 372321 | Aves; Neognathae; Neo | GCA_036971685.1 | NCBI | bPatFas1.hap2 | Chromosome | 06.03.24 | Vertebrate Genomes Project | 17514312 | 71505812 |
| HLpatFasc3A | Patagioenas fasciata | Band-tailed pigeon | Columba fasciata | 372321 | Aves; Neognathae; Neo | GCF_037038585.1 | NCBI | bPatFas1.hap1 | Chromosome | 07.02.25 | Vertebrate Genomes Project | 48246320 | 71669782 |
| HLpatFas1 | Patagioenas fasciata monilis | band-tailed pigeon | Columba fasciata | 372326 | Aves; Neognathae; Neo | GCA_002029285.1 | NCBI | NIATT_ARIZONA | Scaffold | 15.03.17 | University of California, Sant | 17937 | 19987418 |
| HLpatLeuc1A | Patagioenas leucocephala | White-crowned pigeon | Columba leucoceph | 372311 | Aves; Neognathae; Neo | GCA_059453225.1 | NCBI | bPatLeu1.hap1 | Chromosome | 16.07.26 | Vertebrate Genomes Project | 13589189 | 80358555 |
| HLpatMacuAlb1A | Patagioenas maculosa albipen | Spot-winged pigeon | Columba albipennis | 372319 | Aves; Neognathae; Neo | GCA_059453245.1 | NCBI | bPatAlb1.hap1 | Chromosome | 16.07.26 | Vertebrate Genomes Project | 12451950 | 79829173 |
| HLpatPica1A | Patagioenas picazuro | Picazuro pigeon | | 372314 | Aves; Neognathae; Neo | GCA_060040005.1 | NCBI | bPatPic1.hap1 | Chromosome | 12.08.26 | Vertebrate Genomes Project | 15764308 | 79653633 |
| HLpatSpec1A | Patagioenas speciosa | Scaled pigeon | Columba speciosa | 372313 | Aves; Neognathae; Neo | GCA_060039905.1 | NCBI | bPatSpe1.hap1 | Chromosome | 12.08.26 | Vertebrate Genomes Project | 25061543 | 83337149 |
| HLpatSqua1A | Patagioenas squamosa | Scaly-naped pigeon | Columba squamosa | 372312 | Aves; Neognathae; Neo | GCA_059453315.1 | NCBI | bPatSqu1.hap1 | Chromosome | 16.07.26 | Vertebrate Genomes Project | 12745447 | 80498690 |
| HLpavCri1 | Pavo cristatus | Indian peafowl | blue peafowl | 9049 | Aves; Neognathae; Gall | GCA_005519975.1 | NCBI | AIIM_Pcri_1.0 | Scaffold | 20.05.19 | DEPARTMENT OF BIOCHE | 103131 | 190304 |
| HLpavMut1 | Pavo muticus | green peafowl | | 9050 | Aves; Neognathae; Gall | GCA_016647715.1 | NCBI | ASM1664771v1 | Scaffold | 15.01.21 | Kunming Institute of Zoology | 161314 | 2028964 |
| HLpedTor1 | Pedionomus torquatus | plains-wanderer | | 227192 | Aves; Neognathae; Neo | GCA_013398155.1 | NCBI | ASM1339815v1 | Scaffold | 10.07.20 | B10K Consortium | 36855 | 254645 |
| HLpelUri1 | Pelecanoides urinatrix | Common diving petrel | | 37079 | Aves; Neognathae; Neo | GCA_013400755.1 | NCBI | ASM1340075v1 | Scaffold | 10.07.20 | B10K Consortium | 93910 | 250258 |
| HLpelCris2 | Pelecanus crispus | Dalmatian pelican | Pelecanus philippe | 36300 | Aves; Neognathae; Neo | GCA_030463565.1 | NCBI | bPelCri1.pri | Chromosome | 18.07.23 | Vertebrate Genomes Project | 9666746 | 86807213 |
| pelCri1 | Pelecanus crispus | Dalmatian pelican | Pelecanus philippe | 36300 | Aves; Neognathae; Neo | GCF_000687375.1 | NCBI | ASM68737v1 | Scaffold | 09.05.14 | BGI | 21679 | 43364 |
| HLpelEryt1 | Pelecanus erythrorhynchos | American white pelican | 1789,Pelecanus ery | 33618 | Aves; Neognathae; Neo | GCA_051176275.1 | NCBI | bPelEry1_p1.1 | Contig | 02.07.25 | Canada's national platform f | 5571114 | 5571114 |
| HLpenPil1 | Penelope pileata | White-crested guan | | 1118817 | Aves; Neognathae; Gall | GCA_013396635.1 | NCBI | ASM1339663v1 | Scaffold | 10.07.20 | B10K Consortium | 84123 | 732582 |
| HLperHodg1 | Perdix hodgsoniae | Tibetan partridge | Sacfa hodgsoniae | 573593 | Aves; Neognathae; Gall | GCA_035772895.1 | NCBI | ASM3577289v1 | Scaffold | 17.01.24 | Kent State University | 132711 | 9113078 |
| HLperPerd1A | Perdix perdix | Grey partridge | Tetrao perdix,Rebh | 9052 | Aves; Neognathae; Gall | GCA_987270415.1 | NCBI | bPerPer1.hap1.1 | Chromosome | 08.09.26 | WELLCOME SANGER INST | 6185627 | 62460037 |
| HLperAter1 | Periparus ater | Coal Tit | Parus ater,Tannenm | 156567 | Aves; Neognathae; Neo | GCA_032357785.1 | NCBI | ASM3235778v1 | Chromosome | 06.10.23 | Institute of Zoology, Chinese | 9092038 | 74403770 |
| HLpeuTae1 | Peucedramus taeniatus | olive warbler | | 135441 | Aves; Neognathae; Neo | GCA_013400575.1 | NCBI | ASM1340057v1 | Scaffold | 10.07.20 | B10K Consortium | 61982 | 183857 |
| HLpezFla1 | Pezoporus flaviventris | Western Ground Parrot | Pezoporus wallicus | 889875 | Aves; Neognathae; Neo | GCF_033815535.1 | NCBI | CSIRO_AGI_Pfla_v1 | Contig | 20.11.23 | CSIRO Applied Genomics In | 20284492 | 20284492 |
| HLpezOcc1 | Pezoporus occidentalis | Night parrot | Geopsittacus occid | 407982 | Aves; Neognathae; Neo | GCF_034315485.1 | NCBI | CSIRO_AGI_Poc_V1 | Contig | 12.12.23 | CSIRO Applied Genomics In | 5079322 | 5079322 |
| HLpezWal1 | Pezoporus wallicus | Ground parrot | | 35540 | Aves; Neognathae; Neo | GCF_028554395.1 | NCBI | APGP_CSIRO_Pwel_v1 | Contig | 08.02.23 | Rahul Vivek Rane | 3815874 | 3815874 |
| HLphaCur1 | Phaenicophaeus curvirostris | chestnut-breasted malkoha | Cuculus curvirostris | 33595 | Aves; Neognathae; Neo | GCA_032191515.2 | NCBI | BPBGC_Pcur_1.0 | Chromosome | 29.09.23 | Brood Parasitic Bird Genome | 17162444 | 70715910 |
| HLphaAet1A | Phaethon aethereus | red-billed tropicbird | | 37045 | Aves; Neognathae; Neo | GCA_964289735.1 | NCBI | bPhaAeh10.maternal.1 | Chromosome | 28.10.24 | WELLCOME SANGER INST | 2122569 | 85546101 |
| phaLep1 | Phaethon lepturus | White-tailed tropicbird | | 97097 | Aves; Neognathae; Neo | GCF_000687285.1 | NCBI | ASM68728v1 | Scaffold | 08.05.14 | BGI | 22941 | 47896 |
| HLphaSup1 | Phaethornis superciliosus | long-tailed hermit | | 46513 | Aves; Neognathae; Neo | GCA_023637945.1 | NCBI, MPI-CBG | | | 09.03.21 | | 35194150 | 72710393 |
| HLphaNit1 | Phainopepla nitens | Northern phainopepla | | 161653 | Aves; Neognathae; Neo | GCA_013400175.1 | NCBI | ASM1340017v1 | Scaffold | 10.07.20 | B10K Consortium | 74322 | 542914 |
| HLphaAri1 | Phalacrocorax aristotelis | European shag | Leucocarbo aristote | 126867 | Aves; Neognathae; Neo | GCA_949628215.1 | NCBI | bGulAri2.1 | Chromosome | 08.04.23 | WELLCOME SANGER INST | 11420000 | 78889319 |
| HLphaCarb2 | Phalacrocorax carbo | Great cormorant | cormorant,common | 9209 | Aves; Neognathae; Neo | GCF_963921805.1 | NCBI | bPhaCar2.1 | Chromosome | 09.02.24 | WELLCOME SANGER INST | 4631399 | 84621172 |
| phaCar1 | Phalacrocorax carbo | great cormorant | cormorant,common | 9209 | Aves; Neognathae; Neo | GCF_000708925.1 | NCBI | ASM70892v1 | Scaffold | 17.06.14 | BGI | 17343 | 48427 |
| HLuriPel1 | Phalacrocorax pelagicus | Pelagic cormorant | Urile pelagicus,Leu | 2723871 | Aves; Neognathae; Neo | GCA_002173435.1 | NCBI | ASM217343v1 | Scaffold | 06.06.17 | UCLA | 67731 | 1719903 |
| HLphaCol1 | Phasianus colchicus | Ring-necked pheasant | common pheasant | 9054 | Aves; Neognathae; Gall | GCA_004143745.1 | NCBI | ASM414374v1 | Scaffold | 06.02.19 | Shenzhen University | 197843 | 10682894 |
| HLphaCol2 | Phasianus colchicus | Ring-necked pheasant | common pheasant | 9054 | Aves; Neognathae; Gall | GCA_015227605.1 | NCBI | ASM1522760v1 | Scaffold | 04.11.20 | Shanghai Jiao Tong Univers | 1328716 | 59462841 |
| HLphaColc3A | Phasianus colchicus | Ring-necked pheasant | common pheasant | 9054 | Aves; Neognathae; Gall | GCA_987193195.1 | NCBI | bPhaCol1.hap1.1 | Chromosome | 01.09.26 | WELLCOME SANGER INST | 59613751 | 72731597 |
| HLpheLudo1 | Pheucticus ludovicianus | Rose-breasted grosbeak | Loxia ludoviciana | 135444 | Aves; Neognathae; Neo | GCA_051175815.1 | NCBI | bPheLud1_p1.1 | Scaffold | 02.07.25 | Canada's national platform f | 14486001 | 14486001 |
| HLpheMel1 | Pheucticus melanocephalus | Black headed grosbeak | | 371919 | Aves; Neognathae; Neo | GCA_013398405.1 | NCBI | ASM1339840v1 | Scaffold | 10.07.20 | B10K Consortium | 57804 | 697372 |
| HLphoAlb1 | Phoebastria albatrus | Short-tailed albatross | Diomedea albatrus | 54023 | Aves; Neognathae; Neo | GCA_014363385.1 | NCBI | P_albatrus_scaffold_01 | Scaffold | 22.08.20 | Environmental Genomics Of | 43134 | 87989 |
| HLphoImmu1 | Phoebastria immutabilis | Laysan albatross | Diomedea immutab | 54020 | Aves; Neognathae; Neo | GCA_035582775.1 | NCBI | Pimmutabilis_v1 | Scaffold | 11.01.24 | Hong Kong University | 107301 | 1625257 |
| HLphoRose1A | Phoenicopterus roseus | Greater flamingo | red flamingo,flamin | 435638 | Aves; Neognathae; Neo | GCA_988467115.1 | NCBI | bPhoRos1.hap1.1 | Chromosome | 21.10.26 | WELLCOME SANGER INST | 15566939 | 87174972 |
| HLphoRub1 | Phoenicopterus ruber ruber | American flamingo | greater flamingo | 9218 | Aves; Neognathae; Neo | GCA_009819775.1 | NCBI | bPhoRub2.pri | Chromosome | 31.12.19 | Vertebrate Genomes Project | 14700712 | 85472901 |
| HLphoPurp1 | Phoeniculus purpureus | Green woodhoopoe | Promerops purpure | 113189 | Aves; Neognathae; Neo | GCA_028565055.1 | NCBI | ASM2856505v1 | Scaffold | 09.02.23 | Iridian Genomes | 21039 | 18627729 |
| HLphoOchr1 | Phoenicurus ochruros | Black redstart | Motacilla ochruros | 358815 | Aves; Neognathae; Neo | GCA_050234705.1 | NCBI | Blred | Contig | 07.05.25 | Kent State University | 29902800 | 29902800 |
| HLphoPhoe1A | Phoenicurus phoenicurus | Common redstart | redstart,Motacilla p | 121423 | Aves; Neognathae; Neo | GCA_987197005.1 | NCBI | bPhoPho1.hap1.1 | Chromosome | 08.09.26 | WELLCOME SANGER INST | 11662342 | 41131687 |
| HLphyNov1 | Phylidonyris novaehollandiae | New Holland honeyeater | | 266418 | Aves; Neognathae; Neo | GCA_041053245.1 | https://www.biorxiv.org/content/10.1101/2024.08.30.610474v1 | | | 20.07.19 | | 155058 | 3147863 |
| HLphyColl1 | Phylloscopus collybita | Eurasian chiffchaff | Sylvia collybita | 48150 | Aves; Neognathae; Neo | GCA_027886175.1 | NCBI | LUni_PhColl_1 | Contig | 17.01.23 | Lund University | 28093532 | 28093532 |
| HLphyIber1 | Phylloscopus ibericus | Iberian chiffchaff | Phylloscopus collyb | 1689810 | Aves; Neognathae; Neo | GCA_045786995.1 | NCBI | ASM4578699v1 | Scaffold | 06.12.24 | Bird 10,000 Genomes (B10K | 143966 | 20112371 |
| HLphyPror1A | Phylloscopus proregulus | Pallas leaf-warbler | Pallas's Lwaf-Warb | 56435 | Aves; Neognathae; Neo | GCA_987196345.1 | NCBI | bPhyPro1.hap1.1 | Chromosome | 08.09.26 | WELLCOME SANGER INST | 7097548 | 67452790 |
| HLphyTroc1 | Phylloscopus trochiloides | Greenish warbler | Acanthiza trochiloid | 48154 | Aves; Neognathae; Neo | GCA_048593965.1 | NCBI | ASM4859396v1 | Chromosome | 17.03.25 | University of British Columbi | 7376425 | 77876639 |
| HLphyTroc2A | Phylloscopus trochilus | Willow warbler | Motacilla trochilus | 9182 | Aves; Neognathae; Neo | GCA_987197715.1 | NCBI | bPhyTrc2.hap1.1 | Chromosome | 08.09.26 | WELLCOME SANGER INST | 54014025 | 78265034 |
| HLphyTro1 | Phylloscopus trochilus acredula | Willow warbler | | 209779 | Aves; Neognathae; Neo | GCA_002305835.1 | NCBI | ASM230583v1 | Scaffold | 08.06.16 | Lund University | 388702 | 3249743 |
| HLphyWhi1 | Phylloscopus whistleri | Whistlers warbler | Seicercus whistleri | 274622 | Aves; Neognathae; Neo | GCA_017589585.1 | NCBI | ASM1758958v1 | Contig | 26.03.21 | Institute of Zoology, Chinese | 3796120 | 3796120 |
| HLpiaCay1 | Piaya cayana | squirrel cuckoo | | 33601 | Aves; Neognathae; Neo | GCA_013389865.1 | NCBI | ASM1338986v1 | Scaffold | 06.07.20 | B10K Consortium | 44041 | 133717 |
| HLpicPica1A | Pica pica | Eurasian magpie | Corvus pica,Comm | 34924 | Aves; Neognathae; Neo | GCA_987212955.1 | NCBI | bPicPic2.hap1.1 | Chromosome | 08.09.26 | WELLCOME SANGER INST | 35126603 | 77017945 |

### Supplementary Table 8: Bird genomes aligned to the zebra finch T2T assembly.

The reference species is in bold.

| Assembly name | Species | Common name | Other species names | Species Taxonomy ID | Taxonomic Lineage | NCBI accession | Source of assembly | NCBI assembly name | NCBI assembly status | Submission date | Submitter organization | contig N50 (bp) | scaffold N50 (bp) |
|---|---|---|---|---|---|---|---|---|---|---|---|---|---|
| HLpicGym1 | Picathartes gymnocephalus | White necked rockfowl | | 175131 | Aves; Neognathae; Neo | GCA_013390045.1 | NCBI | ASM1339004v1 | Scaffold | 06.07.20 | B10K Consortium | 36514 | 110339 |
| HLpicPub2 | Picoides pubescens | Downy woodpecker | Dendrocopos pube | 118200 | Aves; Neognathae; Neo | GCA_014839835.1 | NCBI | bDryPub1.pri | Chromosome | 30.09.20 | Vertebrate Genomes Project | 19150283 | 38715865 |
| HLpicVir1 | Picus viridis | Eurasian green woodpecker | | 100825 | Aves; Neognathae; Neo | GCA_033816785.1 | NCBI | MNHN_PicVir_1.0 | Chromosome | 22.11.23 | Museum national d'Histoire r | 19899906 | 39164214 |
| HLpioSen1 | Pionus senilis | white-capped parrot | white-crowned parr | 30456 | Aves; Neognathae; Neo | GCA_011762725.1 | NCBI | ASM1176272v1 | Scaffold | 27.03.20 | IRIDIAN GENOMES | 96461 | 17611112 |
| HLpipFil1 | Pipra filicauda | Wire-tailed manakin | | 649802 | Aves; Neognathae; Neo | GCA_003945595.1 | NCBI | ASM394559v1 | Scaffold | 14.12.18 | Smithsonian Institution | 1585402 | 1695450 |
| HLpipChl1 | Piprites chloris | white-winged piprites | | 114369 | Aves; Neognathae; Neo | GCA_013399295.1 | NCBI | ASM1339929v1 | Scaffold | 10.07.20 | B10K Consortium | 75890 | 2866662 |
| HLpitJeff1 | Pithecophaga jefferyi | Philippine eagle | | 321089 | Aves; Neognathae; Neo | GCA_054553165.1 | NCBI | bPithJefferyi_magi_1.0 | Chromosome | 20.01.26 | California Academy of Scien | 45249999 | 45873556 |
| HLpitAlbiAlb1 | Pithys albifrons albifrons | White-plumed antbird | Pipra albifrons | 3385563 | Aves; Neognathae; Neo | GCF_047495875.1 | NCBI | PitAlb_v1 | Chromosome | 07.02.25 | Louisiana State University | 11992177 | 77071861 |
| HLpitSor1 | Pitta sordida | hooded pitta | | 9163 | Aves; Neognathae; Neo | GCA_013390025.1 | NCBI | ASM1339002v1 | Scaffold | 06.07.20 | B10K Consortium | 41696 | 176673 |
| HLplaLeuc1A | Platalea leucorodia | Eurasian spoonbill | | 257867 | Aves; Neognathae; Neo | GCA_965183815.1 | NCBI | bPlaLeu2.hap1.1 | Chromosome | 04.03.25 | WELLCOME SANGER INST | 3299000 | 94714899 |
| HLplaMino1 | Platalea minor | Black-faced spoonbill | | 259913 | Aves; Neognathae; Neo | GCA_037975005.1 | NCBI | CUHK_Pmin_v1 | Scaffold | 05.04.24 | The Chinese University of H | 8684000 | 53081851 |
| HLplaElegEle1 | Platycercus elegans elegans | Crimson rosella | Psittacus elegans | 3394934 | Aves; Neognathae; Neo | GCA_051527235.1 | NCBI | ASM5152723v1 | Scaffold | 24.07.25 | Australian Research Counci | 174443 | 5296303 |
| HLpleNiva1 | Plectrophenax nivalis | Snow bunting | Calcarius nivalis,Er | 161627 | Aves; Neognathae; Neo | GCA_045784665.1 | NCBI | ASM4578466v1 | Scaffold | 06.12.24 | Bird 10,000 Genomes (B10K | 121462 | 6268521 |
| HLpleFalc1 | Plegadis falcinellus | glossy ibis | Tantalus falcinellus | 52788 | Aves; Neognathae; Neo | GCA_045787385.1 | NCBI | ASM4578738v1 | Scaffold | 06.12.24 | Bird 10,000 Genomes (B10K | 48305 | 50846 |
| HLploNig1 | Ploceus nigricollis | Black necked weaver | | 441696 | Aves; Neognathae; Neo | GCA_013399945.1 | NCBI | ASM1339994v1 | Scaffold | 10.07.20 | B10K Consortium | 74004 | 730145 |
| HLpluApr1 | Pluvialis apricaria | European golden plover | | 670352 | Aves; Neognathae; Neo | GCA_017639485.1 | NCBI | bPluApr1.pri | Chromosome | 30.03.21 | Vertebrate Genomes Project | 15203797 | 87527607 |
| HLpluDomi1 | Pluvialis dominica | American golden-plover | Charadrius dominic | 240205 | Aves; Neognathae; Neo | GCA_045787105.1 | NCBI | ASM4578710v1 | Scaffold | 06.12.24 | Bird 10,000 Genomes (B10K | 192384 | 4827776 |
| HLpluSoc1 | Pluvianellus socialis | magellanic plover | | 227228 | Aves; Neognathae; Neo | GCA_013400795.1 | NCBI | ASM1340079v1 | Scaffold | 10.07.20 | B10K Consortium | 48629 | 121952 |
| HLpodStr1 | Podargus strigoides | tawny frogmouth | | 8905 | Aves; Neognathae; Neo | GCA_013399755.1 | NCBI | ASM1339975v1 | Scaffold | 10.07.20 | B10K Consortium | 80636 | 176118 |
| HLpodStri2 | Podargus strigoides | Tawny frogmouth | Caprimulgus strigo | 8905 | Aves; Neognathae; Neo | GCA_028020825.1 | NCBI | bPodStr1.pri | Chromosome | 31.01.23 | Vertebrate Genomes Project | 11637970 | 58393285 |
| HLpodNigr1 | Podiceps nigricollis | Black-necked grebe | | 85099 | Aves; Neognathae; Neo | GCA_055268915.1 | NCBI | bPodNig5_p1.1 | Scaffold | 17.02.26 | Canada's national platform f | 1954624 | 84011633 |
| HLpodPod1 | Podilymbus podiceps | Pied billed grebe | | 9252 | Aves; Neognathae; Neo | GCA_013399565.1 | NCBI | ASM1339956v1 | Scaffold | 10.07.20 | B10K Consortium | 35810 | 692269 |
| HLpoeAtr1 | Poecile atricapillus | Black-capped chickadee | Parus atricapillus,P | 48891 | Aves; Neognathae; Neo | GCA_011421415.1 | NCBI | CUB_Patr_1.0 | Chromosome | 19.03.20 | University of Colorado Boulc | 109509 | 64674564 |
| HLpoeAtri2A | Poecile atricapillus | Black-capped chickadee | Parus atricapillus,P | 48891 | Aves; Neognathae; Neo | GCF_030490865.1 | NCBI | bPoeAtr1.hap1 | Chromosome | 18.07.23 | Vertebrate Genomes Project | 8462732 | 107919339 |
| HLpoeMont1 | Poecile montanus | Willow tit | Poecile montana,P | 48895 | Aves; Neognathae; Neo | GCA_038429875.2 | NCBI | ASM3842987v2 | Chromosome | 05.02.25 | LMU Munich | 16277000 | 76173615 |
| HLpoePalu1A | Poecile palustris | Marsh tit | Parus palustris,Sur | 48890 | Aves; Neognathae; Neo | GCA_987201445.1 | NCBI | bPoePal1.hap1.1 | Chromosome | 08.09.26 | WELLCOME SANGER INST | 58759251 | 76972822 |
| HLpogPus1 | Pogoniulus pusillus | Red-fronted tinkerbird | | 488313 | Aves; Neognathae; Neo | GCA_015220805.1 | NCBI | bPogPus1.pri | Chromosome | 02.11.20 | Vertebrate Genomes Project | 16792259 | 33994490 |
| HLpolCae1 | Polioptila caerulea | Blue gray gnatcatcher | | 66707 | Aves; Neognathae; Neo | GCA_013397295.1 | NCBI | ASM1339729v1 | Scaffold | 10.07.20 | B10K Consortium | 50944 | 602916 |
| HLpolTypu1 | Polyboroides typus | African harrier-hawk | | 321072 | Aves; Neognathae; Neo | GCA_060712505.1 | NCBI | bPolTyp1.1.rep | Chromosome | 01.09.26 | University of Copenhagen | 25840095 | 47341758 |
| HLpomRuf1 | Pomatorhinus ruficollis | streak-breasted scimitar babbler | | 932028 | Aves; Neognathae; Neo | GCA_013401195.1 | NCBI | ASM1340119v1 | Scaffold | 10.07.20 | B10K Consortium | 60017 | 1256354 |
| HLporHoc1 | Porphyrio hochstetteri | South Island takahe | Porphyrio mantelli h | 439704 | Aves; Neognathae; Neo | GCA_020800305.1 | NCBI | bPorHoc1.mat.Z.cur | Chromosome | 08.11.21 | Vertebrate Genomes Project | 13461271 | 71566193 |
| HLporPorz1 | Porzana porzana | Spotted crake | Rallus porzana | 670354 | Aves; Neognathae; Neo | GCA_982556385.1 | NCBI | B10K-D-SM-22 | Scaffold | 02.05.26 | Center for Evolutionary Holo | 193464 | 377835 |
| HLpriSub1 | Prinia subflava | tawny-flanked prinia | | 208062 | Aves; Neognathae; Neo | GCA_021018805.1 | NCBI | Cam_Psub_1.0 | Chromosome | 02.12.21 | University of Missouri | 7984634 | 53574047 |
| HLproAte1 | Probosciger aterrimus | palm cockatoo | Psittacus aterrimus | 141839 | Aves; Neognathae; Neo | GCA_013397665.1 | NCBI | ASM1339766v1 | Scaffold | 10.07.20 | B10K Consortium | 32274 | 198462 |
| HLproSubSub1 | Progne subis subis | Purple martin | | 519845 | Aves; Neognathae; Neo | GCA_022316685.1 | NCBI | UM_PSub_1 | Scaffold | 17.02.22 | University of Manitoba | 3084734 | 6129949 |
| HLproCaf1 | Promerops cafer | Cape sugarbird | | 254652 | Aves; Neognathae; Neo | GCA_013398275.1 | NCBI | ASM1339827v1 | Scaffold | 10.07.20 | B10K Consortium | 128262 | 1179653 |
| HLpruColl1 | Prunella collaris | Alpine accentor | Sturnus collaris | 175133 | Aves; Neognathae; Neo | GCA_045785095.1 | NCBI | ASM4578509v1 | Scaffold | 06.12.24 | Bird 10,000 Genomes (B10K | 157374 | 17539585 |
| HLpruHim1 | Prunella himalayana | Altai accentor | | 670356 | Aves; Neognathae; Neo | GCA_013398875.1 | NCBI | ASM1339887v1 | Scaffold | 10.07.20 | B10K Consortium | 38296 | 1815815 |
| HLpruModu1A | Prunella modularis | Dunnock | Motacilla modularis | 181117 | Aves; Neognathae; Neo | GCA_988280745.1 | NCBI | bPruMod1.hap1.1 | Chromosome | 17.09.26 | WELLCOME SANGER INST | 16243561 | 66584964 |
| HLpruStro1 | Prunella strophiata | Rufous-breasted accentor | Accentor strophiatu | 1351675 | Aves; Neognathae; Neo | GCA_036583965.1 | NCBI | ASM3658396v1 | Scaffold | 13.02.24 | The institute of zoology, CAS | 8724871 | 70679835 |
| HLpsePip1A | Pseudopipra pipra | white-crowned manakin | Pipra pipra,Parus p | 415032 | Aves; Neognathae; Neo | GCF_036250125.1 | NCBI | bDixPip1.hap1 | Chromosome | 31.01.24 | Vertebrate Genomes Project | 10447158 | 75011098 |
| HLpsePip1B | Pseudopipra pipra | white-crowned manakin | Pipra pipra,Parus p | 415032 | Aves; Neognathae; Neo | GCA_036250135.1 | NCBI | bDixPip1.hap2 | Chromosome | 31.01.24 | Vertebrate Genomes Project | 11116877 | 75989417 |
| pseHum1 | Pseudopodoces humilis | Tibetan ground-tit | Podoces humilis,Pa | 181119 | Aves; Neognathae; Neo | GCF_000331425.1 | NCBI | PseHum1.0 | Scaffold | 11.01.13 | Beijing Genomics Institute (B | 165265 | 16337386 |
| HLpsiHae1 | Psilopogon haemacephalus | Coppersmith barbet | | 2585815 | Aves; Neognathae; Neo | GCA_013396835.1 | NCBI | ASM1339683v1 | Scaffold | 10.07.20 | B10K Consortium | 36269 | 297144 |
| HLpsiEch1 | Psittacula echo | Mauritius parakeet | Palaeornis echo,Ps | 232653 | Aves; Neognathae; Neo | GCA_963264785.1 | NCBI | bPsiEch3.1 | Chromosome | 20.08.23 | WELLCOME SANGER INST | 5922112 | 106987384 |
| HLpsiKra1 | Psittacula krameri | Rose-ringed parakeet | Ring-necked Parak | 9228 | Aves; Neognathae; Neo | GCA_002870145.1 | NCBI | P.krameri1.0 | Scaffold | 09.01.18 | DICE | 23132 | 1191622 |
| HLpsiKram2A | Psittacula krameri | Rose-ringed parakeet | Ring-necked Parak | 9228 | Aves; Neognathae; Neo | GCA_988280925.1 | NCBI | bPsiKra1.hap1.1 | Chromosome | 17.09.26 | WELLCOME SANGER INST | 20244165 | 107783655 |
| HLpsiEri1 | Psittacus erithacus | grey parrot | African gray parrot | 57247 | Aves; Neognathae; Neo | GCA_009867235.1 | NCBI | ASM986723v1 | Scaffold | 14.01.20 | IRIDIAN GENOMES | 175666 | 6797924 |
| HLpsiTim1 | Psittacus timneh | Timneh parrot | Psittacus erithacus | 1549196 | Aves; Neognathae; Neo | GCA_009867315.1 | NCBI | ASM986731v1 | Scaffold | 14.01.20 | IRIDIAN GENOMES | 239765 | 13646571 |
| HLpsiGol1 | Psitteuteles goldiei | Goldies lorikeet | | 176074 | Aves; Neognathae; Neo | GCA_010014875.1 | NCBI | ASM1001487v1 | Scaffold | 30.01.20 | IRIDIAN GENOMES | 486424 | 19094663 |
| HLpsoCre1 | Psophia crepitans | common trumpeter | | 54359 | Aves; Neognathae; Neo | GCA_013399095.1 | NCBI | ASM1339909v1 | Scaffold | 10.07.20 | B10K Consortium | 58160 | 468890 |
| HLpteBur1 | Pterocles burchelli | Burchells sandgrouse | | 2585816 | Aves; Neognathae; Neo | GCA_013397535.1 | NCBI | ASM1339753v1 | Scaffold | 10.07.20 | B10K Consortium | 43196 | 594480 |
| HLpteGut1 | Pterocles gutturalis | yellow-throated sandgrouse | | 240206 | Aves; Neognathae; Neo | GCA_009769525.1 | NCBI | bPteGut1.pri | Chromosome | 23.12.19 | Vertebrate Genomes Project | 12131577 | 43262132 |
| HLpteOri1 | Pterocles orientalis | black-bellied sandgrouse | | 227169 | Aves; Neognathae; Neo | GCA_011057875.1 | NCBI | REN_Porient_1.0 | Scaffold | 02.03.20 | International Fund for Houba | 48746 | 1099484 |
| HLptePen1 | Pterocnemia pennata | lesser rhea | Rhea pennata | 8795 | Aves; Palaeognathae; R | GCA_003342835.1 | NCBI | rhePen1 | Scaffold | 26.07.18 | Harvard University | 68142 | 3903569 |
| HLptePhae1 | Pterodroma phaeopygia | Galapagos petre | Oestrelata phaeopy | 53680 | Aves; Neognathae; Neo | GCA_055471825.1 | NCBI | bPteroPhaeo_1.0 | Chromosome | 24.02.26 | California Academy of Scien | 46848837 | 74196310 |
| HLpteCour1 | Pterorhinus courtoisi | Blue-crowned laughingthrush | Garrulax galbanus | 1156347 | Aves; Neognathae; Neo | GCA_054913815.1 | NCBI | ASM5491381v1 | Chromosome | 04.02.26 | Jiangxi Agricultural Universit | 27850013 | 70596790 |
| HLpteMel1 | Pteruthius melanotis | Black eared shrike babbler | | 357074 | Aves; Neognathae; Neo | GCA_013401235.1 | NCBI | ASM1340123v1 | Scaffold | 10.07.20 | B10K Consortium | 34184 | 1869218 |
| HLptiVio1 | Ptilonorhynchus violaceus | satin bowerbird | | 28724 | Aves; Neognathae; Neo | GCA_013397565.1 | NCBI | ASM1339756v1 | Scaffold | 10.07.20 | B10K Consortium | 120946 | 1215016 |

### Supplementary Table 8: Bird genomes aligned to the zebra finch T2T assembly.

The reference species is in bold.

| Assembly name | Species | Common name | Other species names | Species Taxonomy ID | Taxonomic Lineage | NCBI accession | Source of assembly | NCBI assembly name | NCBI assembly status | Submission date | Submitter organization | contig N50 (bp) | scaffold N50 (bp) |
|---|---|---|---|---|---|---|---|---|---|---|---|---|---|
| HLptiLeu1 | Ptilorrhoa leucosticta | Spotted jewel babbler | | 449384 | Aves; Neognathae; Neo | GCA_013396485.1 | NCBI | ASM1339648v1 | Scaffold | 10.07.20 | B10K Consortium | 77643 | 1205068 |
| HLlicPen1 | Ptilotula penicillata | White-plumed honeyeater | Meliphaga penicilla | 481899 | Aves; Neognathae; Neo | GCA_046563585.1 | https://www.biorxiv.org/content/10.1101/2024.08.30.610474v1 | | | 21.12.20 | | 16687468 | 71898266 |
| HLpufLher1 | Puffinus lherminieri | Audubons shearwater | | 47976 | Aves; Neognathae; Neo | GCA_982556185.1 | NCBI | B10K-DU-013-81 | Scaffold | 03.05.26 | Center for Evolutionary Holo | 59671 | 1390083 |
| HLpufMau1 | Puffinus mauretanicus | Balearic shearwater | | 48681 | Aves; Neognathae; Neo | GCA_023333565.1 | NCBI | ASM2333356v1 | Scaffold | 11.05.22 | Universitat de Barcelona | 2082814 | 2125936 |
| HLpufPuff1A | Puffinus puffinus | Manx shearwater | Procellaria puffinus | 48688 | Aves; Neognathae; Neo | GCA_987198025.1 | NCBI | bPufPuf1.hap1.1 | Chromosome | 08.09.26 | WELLCOME SANGER INST | 45826605 | 88762851 |
| HLpufYelk1 | Puffinus yelkouan | Yelkouan shearwater | Procellaria yelkoua | 48685 | Aves; Neognathae; Neo | GCA_045787345.1 | NCBI | ASM4578734v1 | Scaffold | 06.12.24 | Bird 10,000 Genomes (B10K | 152848 | 5857322 |
| HLpycCafe1 | Pycnonotus cafer | Red-vented bulbul | Turdus cafer | 1003839 | Aves; Neognathae; Neo | GCA_053477605.1 | NCBI | IISERB_BUL_v1 | Scaffold | 14.11.25 | Indian Institute of Science E | 3014782 | 3045281 |
| HLpycJoc1 | Pycnonotus jocosus | red-whiskered bulbul | | 182897 | Aves; Neognathae; Neo | GCA_013400435.1 | NCBI | ASM1340043v1 | Scaffold | 10.07.20 | B10K Consortium | 53855 | 218123 |
| HLpycJoco2A | Pycnonotus jocosus | Red-whiskered bulbul | Lanius jocosus | 182897 | Aves; Neognathae; Neo | GCA_987196485.1 | NCBI | bPycJoc1.hap1.1 | Chromosome | 08.09.26 | WELLCOME SANGER INST | 24044578 | 73291005 |
| pygAde1 | Pygoscelis adeliae | Adelie penguin | Pygoscelis adelia | 9238 | Aves; Neognathae; Neo | GCF_000699105.1 | NCBI | ASM69910v1 | Scaffold | 06.06.14 | BGI | 22195 | 5118896 |
| HLpygAnt1 | Pygoscelis antarcticus | chinstrap penguin | Pygoscelis antarcti | 79643 | Aves; Neognathae; Neo | GCA_010078415.1 | NCBI | BGI_Pant.V1 | Scaffold | 31.01.20 | BGI-Shenzhen | 136952 | 6271244 |
| HLpygPap1 | Pygoscelis papua | Gentoo penguin | | 30457 | Aves; Neognathae; Neo | GCA_010090195.1 | NCBI | BGI_Ppap.V1 | Scaffold | 31.01.20 | BGI-Shenzhen | 101329 | 2789995 |
| HLpyrRuf1 | Pyrgilauda ruficollis | rufous-necked snowfinch | Montifringilla ruficol | 221976 | Aves; Neognathae; Neo | GCF_017590135.1 | NCBI | ASM1759013v1 | Scaffold | 26.03.21 | Institute of Zoology, Chinese | 660259 | 9601729 |
| HLpyrNan1 | Pyrocephalus nanus | Galapagos flycatcher | | 1853061 | Aves; Neognathae; Neo | GCA_038380795.1 | NCBI | CAS-CDF_Pyrnan_1.0 | Chromosome | 18.04.24 | California Academy of Scien | 17811915 | 74038366 |
| HLpyrRubi1A | Pyrocephalus rubinus | Vermilion flycatcher | Muscicapa rubinus | 371933 | Aves; Neognathae; Neo | GCA_056882965.1 | NCBI | VEFL_149044.hap1 | Contig | 24.04.26 | Harvard University | 6136263 | 6136263 |
| HLpyrPyrr1A | Pyrrhocorax pyrrhocorax | Red-billed chough | Upupa pyrrhocorax | 56790 | Aves; Neognathae; Neo | GCA_987488855.1 | NCBI | bPyrPyr1.hap1.1 | Chromosome | 04.09.26 | WELLCOME SANGER INST | 38346811 | 84129437 |
| HLpyrMuri1 | Pyrrhula murina | Azores bullfinch | Pyrrhula pyrrhula m | 928672 | Aves; Neognathae; Neo | GCA_965183895.1 | NCBI | bPyrMur1.1 | Chromosome | 04.03.25 | Centro Nacional de An√°lisis | 64819875 | 76036967 |
| HLpyrPyrh1A | Pyrrhula pyrrhula | Eurasian bullfinch | Gimpel,Loxia pyrrh | 37607 | Aves; Neognathae; Neo | GCA_987196105.1 | NCBI | bPyrPyh2.hap1.1 | Chromosome | 08.09.26 | WELLCOME SANGER INST | 39866010 | 74834747 |
| HLpyrCru1 | Pyrrhura cruentata | Blue-throated parakeet | | 311901 | Aves; Neognathae; Neo | GCA_016545565.1 | NCBI | ASM1654556v1 | Scaffold | 06.01.21 | IRIDIAN GENOMES | 100025 | 11488115 |
| HLpyrFro1 | Pyrrhura frontalis | maroon-bellied parakeet | | 211511 | Aves; Neognathae; Neo | GCA_010014865.1 | NCBI | ASM1001486v1 | Scaffold | 30.01.20 | IRIDIAN GENOMES | 86226 | 18208294 |
| HLpyrGri1 | Pyrrhura griseipectus | Gray-breasted parakeet | | 311890 | Aves; Neognathae; Neo | GCA_010014965.1 | NCBI | ASM1001496v1 | Scaffold | 30.01.20 | IRIDIAN GENOMES | 57804 | 4077983 |
| HLpyrLep1 | Pyrrhura lepida | Pearly parakeet | Sittace lepida | 311896 | Aves; Neognathae; Neo | GCA_015163975.1 | NCBI | ASM1516397v1 | Scaffold | 01.11.20 | IRIDIAN GENOMES | 70170 | 2531370 |
| HLpyrMol1 | Pyrrhura molinae | Green-cheeked parakeet | Conurus molinae | 311895 | Aves; Neognathae; Neo | GCA_011763355.1 | NCBI | ASM1176335v1 | Scaffold | 27.03.20 | IRIDIAN GENOMES | 82819 | 4671993 |
| HLpyrPer1 | Pyrrhura perlata | Crimson bellied conure | | 311897 | Aves; Neognathae; Neo | GCA_011763455.1 | NCBI | ASM1176345v1 | Scaffold | 27.03.20 | IRIDIAN GENOMES | 101886 | 3731728 |
| HLquiMajo1A | Quiscalus major | Boat-tailed grackle | | 84780 | Aves; Neognathae; Neo | GCA_047301405.1 | NCBI | bQuiMaj1.1.hap1 | Scaffold | 29.01.25 | Louisiana State University | 3214539 | 70945146 |
| HLquiMex1 | Quiscalus mexicanus | Great-tailed grackle | | 64278 | Aves; Neognathae; Neo | GCA_013399035.1 | NCBI | ASM1339903v1 | Scaffold | 10.07.20 | B10K Consortium | 60532 | 93215 |
| HLralAqua1 | Rallus aquaticus | Water rail | | 54496 | Aves; Neognathae; Neo | GCA_965250365.1 | NCBI | bRalAqu1.1 | Chromosome | 20.04.25 | WELLCOME SANGER INST | 4112000 | 86795660 |
| HLralLim1 | Rallus limicola | Virginia rail | | 156759 | Aves; Neognathae; Neo | GCA_022605955.1 | NCBI | bRalLim1.0.p | Scaffold | 17.03.22 | UCLA | 11906378 | 25302669 |
| HLramSul1 | Ramphastos sulfuratus | Keel billed toucan | | 322582 | Aves; Neognathae; Neo | GCA_013399055.1 | NCBI | ASM1339905v1 | Scaffold | 10.07.20 | B10K Consortium | 38620 | 85980 |
| HLramSwai1 | Ramphastos swainsonii | Chestnut-mandibled toucan | Ramphastos swain | 207748 | Aves; Neognathae; Neo | GCA_040967055.1 | NCBI | ASM4096705v1 | Scaffold | 30.07.24 | Iridian Genomes | 11237 | 35197318 |
| HLramToco1 | Ramphastos toco | Toco toucan | | 95723 | Aves; Neognathae; Neo | GCA_040967075.1 | NCBI | ASM4096707v1 | Scaffold | 30.07.24 | Iridian Genomes | 10117 | 32078995 |
| HLramFasc1 | Ramsayornis fasciatus | Bar-breasted honeyeater | Glyciphila fasciata | 266379 | Aves; Neognathae; Neo | GCA_056825045.1 | NCBI | B10K-D-AMNH-44 | Scaffold | 21.04.26 | Bird 10,000 Genomes (B10K | 101501 | 7804485 |
| HLrecAvo1 | Recurvirostra avosetta | Pied Avocet | | 171275 | Aves; Neognathae; Neo | GCA_004023745.1 | NCBI | ASM402374v1 | Scaffold | 15.01.19 | ConSERT | 10462 | 96778 |
| HLregIgni1A | Regulus ignicapilla | Firecrest | Sylvia ignicapilla,Re | 73322 | Aves; Neognathae; Neo | GCA_987196245.1 | NCBI | bRegIgn1.hap1.1 | Chromosome | 08.09.26 | WELLCOME SANGER INST | 37690637 | 73396697 |
| HLregRegu1A | Regulus regulus | Goldcrest | Motacilla regulus | 68468 | Aves; Neognathae; Neo | GCA_988280725.1 | NCBI | bRegReg1.hap1.1 | Chromosome | 17.09.26 | WELLCOME SANGER INST | 18576000 | 75101213 |
| HLregSat1 | Regulus satrapa | golden-crowned kinglet | | 13245 | Aves; Neognathae; Neo | GCA_013396955.1 | NCBI | ASM1339695v1 | Scaffold | 10.07.20 | B10K Consortium | 28936 | 363229 |
| HLrhaIno1 | Rhabdornis inornatus | Stripe-breasted rhabdornis | | 237438 | Aves; Neognathae; Neo | GCA_013397075.1 | NCBI | ASM1339707v1 | Scaffold | 10.07.20 | B10K Consortium | 152176 | 1047454 |
| HLrhaSib1 | Rhadina sibilatrix | Wood Warbler | | 2585818 | Aves; Neognathae; Neo | GCA_013400275.1 | NCBI | ASM1340027v1 | Scaffold | 10.07.20 | B10K Consortium | 38753 | 335188 |
| HLrhaLeu1 | Rhagologus leucostigma | Mottled berryhunter | | 156170 | Aves; Neognathae; Neo | GCA_013397725.1 | NCBI | ASM1339772v1 | Scaffold | 10.07.20 | B10K Consortium | 141346 | 1441581 |
| HLrheAme1 | Rhea americana | greater rhea | common rhea | 8797 | Aves; Palaeognathae; R | GCA_003343005.1 | NCBI | rheAme1 | Scaffold | 26.07.18 | Harvard University | 88762 | 3949999 |
| HLrhePen1 | Rhea pennata | Lesser rhea | Pterocnemia penna | 8795 | Aves; Palaeognathae; R | GCF_028389875.1 | NCBI | bPtePen1.pri | Chromosome | 06.02.23 | Vertebrate Genomes Project | 19335416 | 82467789 |
| HLrheHof1 | Rhegmatorhina hoffmannsi | white-breasted antbird | Rhegmatorhina hof | 468512 | Aves; Neognathae; Neo | GCA_013398505.1 | NCBI | ASM1339850v1 | Scaffold | 10.07.20 | B10K Consortium | 73812 | 11805716 |
| HLrhiCya1 | Rhinopomastus cyanomelas | common scimitar-bill | | 113115 | Aves; Neognathae; Neo | GCA_013400115.1 | NCBI | ASM1340011v1 | Scaffold | 10.07.20 | B10K Consortium | 114804 | 415862 |
| HLrhiAfr1 | Rhinoptilus africanus | double-banded courser | | 240209 | Aves; Neognathae; Neo | GCA_013400135.1 | NCBI | ASM1340013v1 | Scaffold | 10.07.20 | B10K Consortium | 52916 | 382637 |
| HLrhiDah1 | Rhipidura dahli | Bismarck fantail | | 667186 | Aves; Neognathae; Neo | GCA_013399225.1 | NCBI | ASM1339922v1 | Scaffold | 10.07.20 | B10K Consortium | 98056 | 789307 |
| HLrhoRos1 | Rhodinocichla rosea | Rosy thrush tanager | | 58203 | Aves; Neognathae; Neo | GCA_013396575.1 | NCBI | ASM1339657v1 | Scaffold | 10.07.20 | B10K Consortium | 29643 | 2545584 |
| HLrhyJub1 | Rhynochetos jubatus | kagu | Rhynochetus jubatu | 54386 | Aves; Neognathae; Neo | GCA_013398095.1 | NCBI | ASM1339809v1 | Scaffold | 10.07.20 | B10K Consortium | 91152 | 965071 |
| HLrhyJuba2 | Rhynochetos jubatus | Kagu | Rhynochetus jubatu | 54386 | Aves; Neognathae; Neo | GCA_027574665.1 | NCBI | bRhyJub1.pri | Chromosome | 09.01.23 | Vertebrate Genomes Project | 10485863 | 63592491 |
| HLripRip1 | Riparia riparia | Sand martin | | 88110 | Aves; Neognathae; Neo | GCA_020917445.1 | NCBI | IEE_cmpg_Riparia_riparia_6 | Scaffold | 22.11.21 | Institute of Ecology and Evo | 43283 | 13690488 |
| HLripRipa2A | Riparia riparia | Sand martin | Hirundo riparia | 88110 | Aves; Neognathae; Neo | GCA_987197235.1 | NCBI | bRipRip1.hap1.1 | Chromosome | 08.09.26 | WELLCOME SANGER INST | 26479000 | 69340570 |
| HLrisTri2 | Rissa tridactyla | black-legged kittiwake | Larus tridactylus | 75485 | Aves; Neognathae; Neo | GCF_028500815.1 | NCBI | bRisTri1.patW.cur.20221130 | Chromosome | 09.02.23 | Vertebrate Genomes Project | 15653959 | 88208671 |
| HLrosBen1 | Rostratula benghalensis | greater painted-snipe | | 118793 | Aves; Neognathae; Neo | GCA_013399305.1 | NCBI | ASM1339930v1 | Scaffold | 10.07.20 | B10K Consortium | 78725 | 3398382 |
| HLrynNig1 | Rynchops niger | black skimmer | | 227184 | Aves; Neognathae; Neo | GCA_013400035.1 | NCBI | ASM1340003v1 | Scaffold | 10.07.20 | B10K Consortium | 57549 | 523074 |
| HLsagSer1 | Sagittarius serpentarius | Secretarybird | | 56258 | Aves; Neognathae; Neo | GCA_013399415.1 | NCBI | ASM1339941v1 | Scaffold | 10.07.20 | B10K Consortium | 36754 | 129671 |
| HLsakLuc1 | Sakesphorus luctuosus | Glossy antshrike | | 419690 | Aves; Neognathae; Neo | GCA_013396695.1 | NCBI | ASM1339669v1 | Scaffold | 10.07.20 | B10K Consortium | 84116 | 564384 |
| HLsapAen1 | Sapayoa aenigma | broad-billed sapayoa | | 239371 | Aves; Neognathae; Neo | GCA_013398745.1 | NCBI | ASM1339874v1 | Scaffold | 10.07.20 | B10K Consortium | 60157 | 363559 |
| HLsarCalv1 | Sarcogyps calvus | Red-headed vulture | Vultur calvus | 43579 | Aves; Neognathae; Neo | GCA_040869245.1 | NCBI | ASM4086924v1 | Contig | 25.07.24 | Chulalongkorn University | 28731705 | 28731705 |
| HLsarPapa1A | Sarcoramphus papa | King vulture | Vultur papa,Sarcorh | 43583 | Aves; Neognathae; Neo | GCA_037962945.1 | NCBI | bSarPap1.hap1 | Chromosome | 04.04.24 | Vertebrate Genomes Project | 40899883 | 96420541 |
| HLsaxMau1 | Saxicola maurus maurus | Siberian stonechat | Saxicola maura,Sa | 1187130 | Aves; Neognathae; Neo | GCA_900205225.1 | NCBI | Saxicola_maurus.2 | Scaffold | 28.09.17 | UNIVERSITY OF OXFORD | 96283 | 10035936 |

### Supplementary Table 8: Bird genomes aligned to the zebra finch T2T assembly.

The reference species is in bold.

| Assembly name | Species | Common name | Other species names | Species Taxonomy ID | Taxonomic Lineage | NCBI accession | Source of assembly | NCBI assembly name | NCBI assembly status | Submission date | Submitter organization | contig N50 (bp) | scaffold N50 (bp) |
|---|---|---|---|---|---|---|---|---|---|---|---|---|---|
| HLsaxRubi1 | Saxicola rubicola | European stonechat | Motacilla rubicola,S | 230659 | Aves; Neognathae; Neo | GCA_045785025.1 | NCBI | ASM4578502v1 | Scaffold | 06.12.24 | Bird 10,000 Genomes (B10K | 139914 | 13820699 |
| HLsayPhoe1A | Sayornis phoebe | Eastern phoebe | Muscicapa phoebe | 56315 | Aves; Neognathae; Neo | GCA_055470965.1 | NCBI | bSayPho3.hap1 | Chromosome | 24.02.26 | Vertebrate Genomes Project | 18464113 | 64623597 |
| HLsclMex1 | Sclerurus mexicanus | tawny-throated leaftosser | | 265632 | Aves; Neognathae; Neo | GCA_013396755.1 | NCBI | ASM1339675v1 | Scaffold | 10.07.20 | B10K Consortium | 128486 | 1030170 |
| HLscoRust1 | Scolopax rusticola | Eurasian woodcock | | 100826 | Aves; Neognathae; Neo | GCA_964304615.2 | NCBI | bScoRus3.2 | Chromosome | 18.05.25 | Genoscope | 33298157 | 33678863 |
| HLscoUmbr1 | Scopus umbretta | Hamerkop | | 33581 | Aves; Neognathae; Neo | GCA_013400535.1 | NCBI | ASM1340053v1 | Scaffold | 10.07.20 | B10K Consortium | 16158 | 32357 |
| HLscySup1 | Scytalopus superciliaris | White browed tapaculo | | 312124 | Aves; Neognathae; Neo | GCA_013400415.1 | NCBI | ASM1340041v1 | Scaffold | 10.07.20 | B10K Consortium | 60031 | 632025 |
| HLselPlat1 | Selasphorus platycercus | Broad-tailed hummingbird | Trochilus platycercu | 240704 | Aves; Neognathae; Neo | GCA_054372455.1 | NCBI | SelPlat_v1 | Chromosome | 06.01.26 | UC Berkeley | 27428828 | 72349162 |
| HLselSasi1 | Selasphorus sasin | Allens hummingbird | Ornismya sasin | 371924 | Aves; Neognathae; Neo | GCA_043774175.1 | NCBI | bSelSas1.0.p | Scaffold | 24.10.24 | University of California, Sant | 13046376 | 74144985 |
| HLserLun1 | Serilophus lunatus | silver-breasted broadbill | | 239386 | Aves; Neognathae; Neo | GCA_013399895.1 | NCBI | ASM1339989v1 | Scaffold | 10.07.20 | B10K Consortium | 89885 | 848514 |
| HLserCan2 | Serinus canaria | Common canary | Fringilla canaria Lin | 9135 | Aves; Neognathae; Neo | GCF_022539315.1 | NCBI | serCan2020 | Chromosome | 25.08.22 | Max Planck Institute for Biolo | 12206373 | 72083177 |
| HLserCana3A | Serinus canaria | Common canary | Fringilla canaria,ca | 9135 | Aves; Neognathae; Neo | GCA_055764355.1 | NCBI | bSerCaa1.mat | Chromosome | 10.03.26 | Vertebrate Genomes Project | 11621605 | 76898014 |
| HLsetCorCor2 | Setophaga coronata coronata | myrtle warbler | Dendroica coronata | 1037456 | Aves; Neognathae; Neo | GCA_001746935.2 | NCBI | mywa_2.1 | Chromosome | 08.12.20 | Cornell University | 43576 | 71386623 |
| HLsetKir1 | Setophaga kirtlandii | Kirtlands warbler | Dendroica kirtlandii | 298831 | Aves; Neognathae; Neo | GCA_013399655.1 | NCBI | ASM1339965v1 | Scaffold | 10.07.20 | B10K Consortium | 77437 | 583164 |
| HLsetPalm1 | Setophaga palmarum | Palm warbler | Dendroica palmaru | 231567 | Aves; Neognathae; Neo | GCA_051176245.1 | NCBI | bSetPal1_p1.1 | Scaffold | 02.07.25 | Canada's national platform f | 9559700 | 9559700 |
| HLsetPet1 | Setophaga petechia | yellow warbler | Dendroica petechia | 123631 | Aves; Neognathae; Neo | GCA_024362935.1 | NCBI | bSetPet1.0.p | Scaffold | 22.07.22 | UCLA | 6807045 | 21188473 |
| HLsetStri1 | Setophaga striata | Blackpoll warbler | black-poll warbler,D | 1212470 | Aves; Neognathae; Neo | GCA_045784235.1 | NCBI | ASM4578423v1 | Scaffold | 06.12.24 | Bird 10,000 Genomes (B10K | 146435 | 29315148 |
| HLshoAlbi1 | Sholicola albiventris | White-bellied shortwing | White-bellied blue r | 958669 | Aves; Neognathae; Neo | GCA_050043525.1 | NCBI | bShoAlb1.1 | Scaffold | 30.04.25 | Indian Institute of Science Ed | 26829641 | 68641415 |
| HLsiaSia1 | Sialia sialis | eastern bluebird | Motacilla sialis | 172413 | Aves; Neognathae; Neo | GCA_009812075.1 | NCBI | Ss_LA_1.0 | Scaffold | 31.12.19 | Louisiana State University | 53982 | 32306702 |
| HLsibForm1 | Sibirionetta formosa | Baikal teal | Nettion formosa,An | 56278 | Aves; Neognathae; Gall | GCA_054883605.1 | NCBI | SKLAFABB.AnasFor1.0 | Chromosome | 30.01.26 | China Agricultural University | 36461813 | 76402273 |
| HLsitCaro1A | Sitta carolinensis | White-breasted nuthatch | | 50250 | Aves; Neognathae; Neo | GCA_054054645.1 | NCBI | bSitCar1.hap1 | Chromosome | 17.12.25 | Vertebrate Genomes Project | 12525117 | 45476553 |
| HLsitEur1 | Sitta europaea | wood nuthatch | Kleiber | 50251 | Aves; Neognathae; Neo | GCA_013400255.1 | NCBI | ASM1340025v1 | Scaffold | 10.07.20 | B10K Consortium | 79571 | 660828 |
| HLsmiBrev1 | Smicrornis brevirostris | Weebill | Psilopus brevirostri | 117206 | Aves; Neognathae; Neo | GCA_056825575.1 | NCBI | B10K-D-AMNH-43 | Scaffold | 21.04.26 | Bird 10,000 Genomes (B10K | 96825 | 8027660 |
| HLsmiCap1 | Smithornis capensis | African broadbill | | 363769 | Aves; Neognathae; Neo | GCA_013396465.1 | NCBI | ASM1339646v1 | Scaffold | 10.07.20 | B10K Consortium | 67220 | 1785105 |
| HLsomMoll1A | Somateria mollissima | Common eider | Anas mollissima,So | 76058 | Aves; Neognathae; Gall | GCA_951411735.1 | NCBI | bSomMol1.h1.1 | Chromosome | 27.06.23 | EBP Norway | 7862886 | 77552753 |
| HLspaClyp1A | Spatula clypeata | Northern shoveler | 1758),shoveler,Ana | 75838 | Aves; Neognathae; Gall | GCA_977066335.1 | NCBI | bSpaCly1.hap1.1 | Chromosome | 28.11.25 | WELLCOME SANGER INST | 3649032 | 76684505 |
| HLspeFor1 | Spelaeornis formosus | spotted wren-babbler | Elachura formosus | 1463973 | Aves; Neognathae; Neo | GCA_013398795.1 | NCBI | ASM1339879v1 | Scaffold | 10.07.20 | B10K Consortium | 43159 | 1152566 |
| HLsphDem1 | Spheniscus demersus | jackass penguin | | 92683 | Aves; Neognathae; Neo | GCA_010077935.1 | NCBI | BGI_Sdem.V1 | Scaffold | 31.01.20 | BGI-Shenzhen | 109372 | 15386364 |
| HLsphDeme2A | Spheniscus demersus | Jackass penguin | Diomedea demersa | 92683 | Aves; Neognathae; Neo | GCA_050947425.1 | NCBI | bSphDem1.hap1 | Chromosome | 17.06.25 | Vertebrate Genomes Project | 18147389 | 88319617 |
| HLsphHum1 | Spheniscus humboldti | Humboldts penguin | | 9240 | Aves; Neognathae; Neo | GCA_010076325.1 | NCBI | BGI_Shum.V1 | Scaffold | 31.01.20 | BGI-Shenzhen | 35021 | 6229819 |
| HLsphHumb2 | Spheniscus humboldti | Humboldts penguin | | 9240 | Aves; Neognathae; Neo | GCA_027474245.1 | NCBI | bSphHub1.pri | Chromosome | 28.12.22 | Vertebrate Genomes Project | 13936613 | 89079306 |
| HLsphMag1 | Spheniscus magellanicus | Magellanic penguin | | 37081 | Aves; Neognathae; Neo | GCA_010076225.1 | NCBI | BGI_Smag.V1 | Scaffold | 31.01.20 | BGI-Shenzhen | 101702 | 12679469 |
| HLsphMen1 | Spheniscus mendiculus | Galapagos penguin | | 156760 | Aves; Neognathae; Neo | GCA_010077915.1 | NCBI | BGI_Smen.V1 | Scaffold | 31.01.20 | BGI-Shenzhen | 81907 | 381910 |
| HLsphMen2 | Spheniscus mendiculus | Galapagos penguin | | 156760 | Aves; Neognathae; Neo | GCA_003264655.1 | NCBI | ASM326465v1 | Scaffold | 25.06.18 | Center for Bioinformatics and | 22339 | 5226231 |
| HLspiPinu1 | Spinus pinus | Pine siskin | Fringilla pinus,Card | 2201931 | Aves; Neognathae; Neo | GCA_053477405.1 | NCBI | bSpiPin_pri1.0 | Chromosome | 14.11.25 | California State University, S | 19100671 | 63847955 |
| HLspiSpin1A | Spinus spinus | Eurasian siskin | Fringilla spinus,Zeis | 160760 | Aves; Neognathae; Neo | GCA_987197695.1 | NCBI | bSpiSpi3.hap1.1 | Chromosome | 02.09.26 | WELLCOME SANGER INST | 72600538 | 72600538 |
| HLspiTris1A | Spinus tristis | American goldfinch | Carduelis tristis,Frin | 54773 | Aves; Neognathae; Neo | GCA_057381415.1 | NCBI | bSpiTri1.hap1 | Chromosome | 11.05.26 | Vertebrate Genomes Project | 10377979 | 67583936 |
| HLspiTyr1 | Spizaetus tyrannus | black hawk-eagle | | 252798 | Aves; Neognathae; Neo | GCA_013399215.1 | NCBI | ASM1339921v1 | Scaffold | 10.07.20 | B10K Consortium | 72446 | 1501215 |
| HLspiPass1A | Spizella passerina | Chipping sparrow | Fringilla passerina | 40210 | Aves; Neognathae; Neo | GCA_056783625.1 | NCBI | bSpiPas1.hap1 | Chromosome | 16.04.26 | Vertebrate Genomes Project | 5183287 | 59987740 |
| HLspoHyp1 | Sporophila hypoxantha | tawny-bellied seedeater | | 256693 | Aves; Neognathae; Neo | GCA_002167245.1 | NCBI | SpoHypox2.0 | Scaffold | 05.06.17 | Cornell University | 1043501 | 7965281 |
| HLspoIber1 | Sporophila iberaensis | Ibera seedeater | | 2778208 | Aves; Neognathae; Neo | GCA_053841595.1 | NCBI | ASM5384159v1 | Contig | 05.12.25 | Cornell University | 47202461 | 47202461 |
| HLsteCari4A | Steatornis caripensis | Oilbird | | 48435 | Aves; Neognathae; Neo | GCA_054099775.1 | NCBI | bSteCar1.hap1 | Chromosome | 18.12.25 | Vertebrate Genomes Project | 44324291 | 84204331 |
| HLstePar1 | Stercorarius parasiticus | Parasitic jaeger | | 54059 | Aves; Neognathae; Neo | GCA_013396915.1 | NCBI | ASM1339691v1 | Scaffold | 10.07.20 | B10K Consortium | 107045 | 644604 |
| HLsteHir1 | Sterna hirundo | Common tern | Flussseeschwalbe | 108405 | Aves; Neognathae; Neo | GCA_009819605.1 | NCBI | bSteHir1.pri | Chromosome | 31.12.19 | Vertebrate Genomes Project | 22002498 | 85487239 |
| HLstePara1A | Sterna paradisaea | Arctic tern | | 279953 | Aves; Neognathae; Neo | GCA_987197735.1 | NCBI | bStePaa1.hap1.1 | Chromosome | 08.09.26 | WELLCOME SANGER INST | 45922148 | 86783612 |
| HLsteDen1 | Sterrhoptilus dennistouni | Golden crowned babbler | | 2585820 | Aves; Neognathae; Neo | GCA_013397095.1 | NCBI | ASM1339709v1 | Scaffold | 10.07.20 | B10K Consortium | 50778 | 955539 |
| HLstiNae1 | Stictonetta naevosa | freckled duck | | 45637 | Aves; Neognathae; Gall | GCA_011074415.1 | NCBI | BPBGC_Snae_1.0 | Chromosome | 10.03.20 | Brood Parasitic Bird Genome | 136958 | 10707530 |
| HLstrDec1A | Streptopelia decaocto | Eurasian collared-dove | | 177147 | Aves; Neognathae; Neo | GCA_964273445.1 | NCBI | bStrDea1.hap1.1 | Chromosome | 04.10.24 | WELLCOME SANGER INST | 2425281 | 78754139 |
| HLstrTran1A | Streptopelia tranquebarica | Red collared dove | Columba tranqueba | 177154 | Aves; Neognathae; Neo | GCA_060134295.1 | NCBI | bStrTra1.hap1 | Chromosome | 12.08.26 | Vertebrate Genomes Project | 24152947 | 79051116 |
| HLstrTur1 | Streptopelia turtur | European turtle dove | | 177155 | Aves; Neognathae; Neo | GCA_901699155.1 | NCBI | bStrTur1.1 | Chromosome | 05.06.19 | SC | 3790373 | 80150727 |
| HLstrHab1 | Strigops habroptila | Kakapo | Strigops habroptilis | 2489341 | Aves; Neognathae; Neo | GCA_004027225.1 | NCBI | bStrHab1_v1.p | Chromosome | 18.01.19 | Vertebrate Genomes Project | 9454100 | 83147210 |
| HLstrAluc1A | Strix aluco | Tawny owl | Waldkauz | 111821 | Aves; Neognathae; Neo | GCA_031877795.1 | NCBI | bStrAlu1.hap1 | Chromosome | 25.09.23 | Vertebrate Genomes Project | 11872084 | 89389700 |
| HLstrNebu1 | Strix nebulosa | Great grey owl | | 126836 | Aves; Neognathae; Neo | GCA_051313305.1 | NCBI | bStrNeb1_p1.2 | Chromosome | 14.07.25 | Canada's national platform f | 9243205 | 63843017 |
| HLstrOcc1 | Strix occidentalis caurina | northern spotted owl | Ciccaba occidental | 311401 | Aves; Neognathae; Neo | GCA_002372975.1 | NCBI | Soccid_v01 | Scaffold | 26.09.17 | California Academy of Scien | 159062 | 3983020 |
| HLstrOccCau2 | Strix occidentalis caurina | northern spotted owl | Syrnium occidental | 311401 | Aves; Neognathae; Neo | GCA_002372975.2 | NCBI | StrOccCau_2.0 | Scaffold | 12.04.21 | California Academy of Scien | 172291 | 20549776 |
| HLstrUral1 | Strix uralensis | Ural owl | | 36305 | Aves; Neognathae; Neo | GCF_047716275.1 | NCBI | bStrUra1 | Chromosome | 12.02.25 | Leibniz Institute for the Analy | 16359274 | 90173155 |
| HLstrCin1 | Struthidea cinerea | Apostlebird | | 181839 | Aves; Neognathae; Neo | GCA_013397865.1 | NCBI | ASM1339786v1 | Scaffold | 10.07.20 | B10K Consortium | 74270 | 1098961 |
| HLstrCame2A | Struthio camelus | African ostrich | ostrich,Struthio cam | 8801 | Aves; Palaeognathae; S | GCF_040807025.1 | NCBI | bStrCam1.hap1 | Chromosome | 22.07.24 | Vertebrate Genomes Project | 28829471 | 84633522 |
| strCam1 | Struthio camelus australis | African ostrich | ostrich,Struthio cam | 441894 | Aves; Palaeognathae; S | GCF_000698965.1 | NCBI | ASM69896v1 | Scaffold | 06.06.14 | BGI | 34997 | 3593425 |
| HLstuVul1 | Sturnus vulgaris | Common starling | starling,European s | 9172 | Aves; Neognathae; Neo | GCA_001447265.1 | NCBI | Sturnus_vulgaris-1.0 | Scaffold | 20.11.15 | McDonnell Genome Institute | 151865 | 3416708 |

### Supplementary Table 8: Bird genomes aligned to the zebra finch T2T assembly.

The reference species is in bold.

| Assembly name | Species | Common name | Other species names | Species Taxonomy ID | Taxonomic Lineage | NCBI accession | Source of assembly | NCBI assembly name | NCBI assembly status | Submission date | Submitter organization | contig N50 (bp) | scaffold N50 (bp) |
|---|---|---|---|---|---|---|---|---|---|---|---|---|---|
| HLstuVulg2A | Sturnus vulgaris | Common starling | starling,European s | 9172 | Aves; Neognathae; Neo | GCA_052056855.1 | NCBI | bStuVul1.hap1 | Chromosome | 15.08.25 | Vertebrate Genomes Project | 14719593 | 73111058 |
| HLsulDac1 | Sula dactylatra | masked booby,white booby | | 56068 | Aves; Neognathae; Neo | GCA_013389905.1 | NCBI | ASM1338990v1 | Scaffold | 06.07.20 | B10K Consortium | 38906 | 156242 |
| HLsulLeuc1 | Sula leucogaster | Brown booby | Pelecanus leucoga | 57661 | Aves; Neognathae; Neo | GCA_045787245.1 | NCBI | ASM4578724v1 | Scaffold | 06.12.24 | Bird 10,000 Genomes (B10K | 159547 | 11631035 |
| HLsulNebo1 | Sula nebouxii | Blue-footed booby | | 37087 | Aves; Neognathae; Neo | GCA_047404275.1 | NCBI | ASM4740427v1 | Scaffold | 04.02.25 | Iridian Genomes | 1215 | 1607336 |
| HLsurUlul1 | Surnia ulula | Northern hawk-owl | Strix ulula | 69940 | Aves; Neognathae; Neo | GCA_045785065.1 | NCBI | ASM4578506v1 | Scaffold | 06.12.24 | Bird 10,000 Genomes (B10K | 160991 | 24509715 |
| HLsylAtr1 | Sylvia atricapilla | blackcap | | 48155 | Aves; Neognathae; Neo | GCA_009819655.1 | NCBI | bSylAtr1.pri | Chromosome | 31.12.19 | Vertebrate Genomes Project | 7345957 | 72978054 |
| HLsylBor1 | Sylvia borin | garden warbler | Sylvia simplex | 73324 | Aves; Neognathae; Neo | GCA_014839755.1 | NCBI | bSylBor1.pri | Chromosome | 30.09.20 | Vertebrate Genomes Project | 31914676 | 72750092 |
| HLsylVir1 | Sylvietta virens | Green crombec | | 208069 | Aves; Neognathae; Neo | GCA_013399515.1 | NCBI | ASM1339951v1 | Scaffold | 10.07.20 | B10K Consortium | 33668 | 2514434 |
| HLsyrMik1 | Syrmaticus mikado | Mikado pheasant | | 9065 | Aves; Neognathae; Gall | GCA_003435085.1 | NCBI | NTU_Smik_1.2 | Scaffold | 31.08.18 | National Taiwan University | 107959 | 11324524 |
| HLtacRub1 | Tachuris rubrigastra | Many colored rush tyrant | | 495162 | Aves; Neognathae; Neo | GCA_013396555.1 | NCBI | ASM1339655v1 | Scaffold | 10.07.20 | B10K Consortium | 66111 | 2761092 |
| HLtacRufi1A | Tachybaptus ruficollis | Little grebe | Colymbus ruficollis | 100828 | Aves; Neognathae; Neo | GCA_987562195.1 | NCBI | bTacRuf1.hap1.1 | Chromosome | 09.09.26 | WELLCOME SANGER INST | 16327741 | 80823261 |
| HLtadTado1 | Tadorna tadorna | Common shelduck | Anas tadorna | 75865 | Aves; Neognathae; Gall | GCA_045784645.1 | NCBI | ASM4578464v1 | Scaffold | 06.12.24 | Bird 10,000 Genomes (B10K | 168683 | 6647627 |
| HLtadTado2A | Tadorna tadorna | Common shelduck | Anas tadorna | 75865 | Aves; Neognathae; Gall | GCA_987308825.1 | NCBI | bTadTad1.hap1.1 | Chromosome | 08.09.26 | WELLCOME SANGER INST | 41348119 | 78962382 |
| **HLtaeGutt6** | **Taeniopygia guttata** | **Zebra finch** | **Poephila guttata,T** | **59729** | **Aves; Neognathae; Ne** | **GCF_048771995.1** | **NCBI** | **bTaeGut7.mat** | **Chromosome** | **21.03.25** | **Vertebrate Genomes Proje** | **65033001** | **72089520** |
| HLtapNae1 | Tapera naevia | Striped cuckoo | | 78212 | Aves; Neognathae; Neo | GCA_033556795.1 | NCBI, Harvard | | | 11.05.23 | | 8509748 | 8509748 |
| HLtauEry1 | Tauraco erythrolophus | red-crested turaco | | 121530 | Aves; Neognathae; Neo | GCA_009769465.1 | NCBI | bTauEry1.pri | Chromosome | 19.12.19 | Vertebrate Genomes Project | 11927027 | 85562082 |
| HLtauLeuc1 | Tauraco leucotis | White-cheeked turaco | Tauraco leucotis (R | 119416 | Aves; Neognathae; Neo | GCA_041045085.1 | NCBI | ASM4104508v1 | Scaffold | 05.08.24 | Iridian Genomes | 843 | 1814163 |
| HLtetUro1 | Tetrao urogallus | Western capercaillie | | 100830 | Aves; Neognathae; Gall | GCA_951394365.1 | NCBI | bTetUro1.1 | Chromosome | 15.06.23 | WELLCOME SANGER INST | 1909808 | 71401156 |
| HLtetTet1 | Tetrax tetrax | Little bustard | | 172684 | Aves; Neognathae; Neo | GCA_009806455.1 | NCBI | REN_Tetrax_1.0 | Scaffold | 27.12.19 | International Fund for Houba | 43434 | 389676 |
| HLthaSand1A | Thalasseus sandvicensis | Sandwich tern | Sterna sandvicensi | 126723 | Aves; Neognathae; Neo | GCA_987195995.1 | NCBI | bThaSan1.hap1.1 | Chromosome | 08.09.26 | WELLCOME SANGER INST | 66168877 | 85247316 |
| HLtheCae1 | Theristicus caerulescens | plumbeous ibis | Harpiprion caerules | 1118847 | Aves; Neognathae; Neo | GCA_020745775.1 | NCBI | bTheCae1.pri.cur | Chromosome | 05.11.21 | Vertebrate Genomes Project | 37098842 | 101368359 |
| HLthiOrb1 | Thinocorus orbignyianus | Gray breasted seedsnipe | Thinocorus orbigny | 161742 | Aves; Neognathae; Neo | GCA_013400375.1 | NCBI | ASM1340037v1 | Scaffold | 10.07.20 | B10K Consortium | 75634 | 845400 |
| HLthrAeth1 | Threskiornis aethiopicus | Sacred ibis | Threskiornis aethio | 100858 | Aves; Neognathae; Neo | GCA_028583065.1 | NCBI | ASM2858306v1 | Scaffold | 10.02.23 | Iridian Genomes | 32973 | 90113662 |
| HLthrAeth2A | Threskiornis aethiopicus | Sacred ibis | Threskiornis aethio | 100858 | Aves; Neognathae; Neo | GCA_988323935.1 | NCBI | bThrAet1.hap1.1 | Chromosome | 04.10.26 | WELLCOME SANGER INST | 75836901 | 103462709 |
| HLthrLud1 | Thryothorus ludovicianus | Carolina wren | | 74200 | Aves; Neognathae; Neo | GCA_013397245.1 | NCBI | ASM1339724v1 | Scaffold | 10.07.20 | B10K Consortium | 60402 | 495202 |
| tinGut2 | Tinamus guttatus | white-throated tinamou | | 94827 | Aves; Palaeognathae; T | GCF_000705375.1 | NCBI | ASM70537v2 | Scaffold | 05.08.14 | BGI | 29773 | 246268 |
| HLtocDeck1 | Tockus deckeni | Von der Deckens hornbill | Buceros deckeni | 175819 | Aves; Neognathae; Neo | GCA_046766075.1 | NCBI | ASM4676607v1 | Scaffold | 19.01.25 | Iridian Genomes | 30912 | 39430287 |
| HLtodChloCol1 | Todiramphus chloris collaris | Collared kingfisher | Alcedo chloris,Halc | 1651259 | Aves; Neognathae; Neo | GCA_025345505.1 | NCBI | ASM2534550v1 | Scaffold | 21.09.22 | Field Museum of Natural His | 148777 | 17505536 |
| HLtodCinn1 | Todiramphus cinnamominus | Micronesian kingfisher | Halcyon cinnamom | 1006542 | Aves; Neognathae; Neo | GCA_033439825.1 | NCBI | ASM3343982v1 | Scaffold | 08.11.23 | IRIDIAN GENOMES | 26668 | 60279 |
| HLtodMex1 | Todus mexicanus | puerto rican tody | | 135184 | Aves; Neognathae; Neo | GCA_013389965.1 | NCBI | ASM1338996v1 | Scaffold | 06.07.20 | B10K Consortium | 8743 | 12670 |
| HLtoxRed1 | Toxostoma redivivum | California thrasher | | 99882 | Aves; Neognathae; Neo | GCA_013397375.1 | NCBI | ASM1339737v1 | Scaffold | 10.07.20 | B10K Consortium | 88070 | 747747 |
| HLtraTemm1 | Tragopan temminckii | Temmincks tragopan | Satyra temminckii | 9071 | Aves; Neognathae; Gall | GCA_028571105.1 | NCBI | ASM2857110v1 | Scaffold | 09.02.23 | Iridian Genomes | 16512 | 45914079 |
| HLtreVern1A | Treron vernans | Pink-necked green-pigeon | Columba vernans | 115702 | Aves; Neognathae; Neo | GCA_059801405.1 | NCBI | bTreVer1.hap1 | Chromosome | 04.08.26 | Vertebrate Genomes Project | 10661514 | 80507684 |
| HLtriMol2 | Trichoglossus moluccanus | rainbow lorikeet | Trichoglossus haer | 1549204 | Aves; Neognathae; Neo | GCA_041053225.1 | https://www.biorxiv.org/content/10.1101/2024.08.30.610474v1 | | | 02.03.20 | | 91449 | 72769352 |
| HLtriLeu1 | Tricholaema leucomelas | pied barbet | | 240729 | Aves; Neognathae; Neo | GCA_013400475.1 | NCBI | ASM1340047v1 | Scaffold | 10.07.20 | B10K Consortium | 77267 | 294019 |
| HLtriCrin1 | Tricholestes criniger | Hairy-backed bulbul | Brachypodius crinig | 147060 | Aves; Neognathae; Neo | GCA_056825145.1 | NCBI | B10K-D-AMNH-2 | Scaffold | 21.04.26 | Bird 10,000 Genomes (B10K | 66405 | 3425230 |
| HLtriEryt1 | Tringa erythropus | Spotted redshank | Scolopax erythropu | 272050 | Aves; Neognathae; Neo | GCA_045787125.1 | NCBI | ASM4578712v1 | Scaffold | 06.12.24 | Bird 10,000 Genomes (B10K | 197839 | 17879394 |
| HLtriFlav1 | Tringa flavipes | Lesser yellowlegs | Scolopax flavipes | 161739 | Aves; Neognathae; Neo | GCA_045782655.1 | NCBI | ASM4578265v1 | Scaffold | 06.12.24 | Bird 10,000 Genomes (B10K | 100986 | 579100 |
| HLtriTota1A | Tringa totanus | Common redshank | Scolopax totanus | 171271 | Aves; Neognathae; Neo | GCA_986271405.1 | NCBI | bTriTot1.hap1.1 | Chromosome | 06.07.26 | WELLCOME SANGER INST | 3596000 | 56285534 |
| HLtroEll1 | Trochalopteron elliotii | Elliots laughingthrush | Garrulax ellioti,Garr | 520170 | Aves; Neognathae; Neo | GCA_024734555.1 | NCBI | CL100093368_L02 | Scaffold | 23.08.22 | Institute of Zoology, Chinese | 115278 | 2732127 |
| HLtroAedo1A | Troglodytes aedon | House wren | | 58211 | Aves; Neognathae; Neo | GCA_057917895.1 | NCBI | bTroAed1.hap1 | Chromosome | 01.06.26 | Vertebrate Genomes Project | 18857630 | 72911710 |
| HLtroTrog1A | Troglodytes troglodytes | Eurasian wren | Nannus troglodytes | 36278 | Aves; Neognathae; Neo | GCA_987195935.1 | NCBI | bTroTro1.hap1.1 | Chromosome | 08.09.26 | WELLCOME SANGER INST | 29180000 | 76236200 |
| HLtroMel1 | Trogon melanurus | black-tailed trogon | | 56311 | Aves; Neognathae; Neo | GCA_013399275.1 | NCBI | ASM1339927v1 | Scaffold | 10.07.20 | B10K Consortium | 51448 | 600933 |
| HLtroSur1 | Trogon surrucura | Suruca trogon | | 297711 | Aves; Neognathae; Neo | GCA_020746105.1 | NCBI | bTroSur1.pri.cur | Chromosome | 05.11.21 | Vertebrate Genomes Project | 16237294 | 82617956 |
| HLturIlia1 | Turdus iliacus | Redwing | | 411526 | Aves; Neognathae; Neo | GCA_965287035.1 | NCBI | bTurIli2.1 | Chromosome | 07.06.25 | Genoscope CEA | 8414000 | 70769131 |
| HLturMeru1 | Turdus merula | Blackbird | Amsel,Eurasian bla | 9187 | Aves; Neognathae; Neo | GCA_965287015.2 | NCBI | bTurMer3.2 | Chromosome | 05.12.25 | Genoscope CEA | 32937796 | 71343807 |
| HLturMigr1A | Turdus migratorius | American robin | robin | 9188 | Aves; Neognathae; Neo | GCA_052324695.1 | NCBI | bTurMig1.hap1 | Chromosome | 28.08.25 | Vertebrate Genomes Project | 13640387 | 68099324 |
| HLturPhil1 | Turdus philomelos | Song thrush | Singdrossel | 127946 | Aves; Neognathae; Neo | GCA_965287025.1 | NCBI | bTurPhi1.1 | Chromosome | 07.06.25 | Genoscope CEA | 7452025 | 62560071 |
| HLturRuf1 | Turdus rufiventris | rufous-bellied thrush | | 311356 | Aves; Neognathae; Neo | GCA_013186435.1 | NCBI | ASM1318643v1 | Scaffold | 28.05.20 | LNCC | 34001 | 4184613 |
| HLturVel1 | Turnix velox | Little buttonquail | Hemipodius velox | 2529409 | Aves; Neognathae; Neo | GCA_013400935.1 | NCBI | ASM1340093v1 | Scaffold | 10.07.20 | B10K Consortium | 44031 | 151069 |
| HLtymCup1 | Tympanuchus cupido pinnatus | greater prairie chicken | | 211916 | Aves; Neognathae; Gall | GCA_001870855.1 | NCBI | T_cupido_pinnatus_GPC_34 | Scaffold | 07.11.16 | Revive & Restore Heath Hen | 47484 | 12138678 |
| HLtymPal1 | Tympanuchus pallidicinctus | Lesser prairie-chicken | Cupidonia cupido p | 109042 | Aves; Neognathae; Gall | GCF_026119805.1 | NCBI | pur_lepc_1.0 | Scaffold | 10.11.22 | Purdue University | 19124196 | 45339891 |
| HLtyrSav1 | Tyrannus savana | Fork-tailed flycatcher | | 137541 | Aves; Neognathae; Neo | GCA_013399735.1 | NCBI | ASM1339973v1 | Scaffold | 10.07.20 | B10K Consortium | 72317 | 436182 |
| HLtytAlb3 | Tyto alba | Barn owl | Strix alba,Schleiere | 56313 | Aves; Neognathae; Neo | GCF_018691265.1 | NCBI | T.alba_DEE_v4.0 | Scaffold | 03.06.21 | University of Lausanne | 17955177 | 36032128 |
| HLupuEpo1 | Upupa epops | Eurasian hoopoe | | 57439 | Aves; Neognathae; Neo | GCA_013397515.1 | NCBI | ASM1339751v1 | Scaffold | 10.07.20 | B10K Consortium | 49406 | 227838 |
| HLuriAal1 | Uria aalge | common murre | Atlantic murre,Guill | 13746 | Aves; Neognathae; Neo | GCA_013401055.1 | NCBI | ASM1340105v1 | Scaffold | 10.07.20 | B10K Consortium | 23216 | 11658233 |
| HLuriLom1 | Uria lomvia | thick-billed guillemot | | 28711 | Aves; Neognathae; Neo | GCA_002289315.1 | NCBI | UriLom_1.1 | Scaffold | 11.09.17 | Cornell University | 24899 | 15847591 |
| HLuroInd1 | Urocolius indicus | Red faced mousebird | Colius indicus | 458196 | Aves; Neognathae; Neo | GCA_013401255.1 | NCBI | ASM1340125v1 | Scaffold | 10.07.20 | B10K Consortium | 94415 | 261726 |
| HLuroPyl1 | Urocynchramus pylzowi | Przevalskis finch | | 571890 | Aves; Neognathae; Neo | GCA_013397555.1 | NCBI | ASM1339755v1 | Scaffold | 10.07.20 | B10K Consortium | 53989 | 858275 |

### Supplementary Table 8: Bird genomes aligned to the zebra finch T2T assembly.

The reference species is in bold.

| Assembly name | Species | Common name | Other species names | Species Taxonomy ID | Taxonomic Lineage | NCBI accession | Source of assembly | NCBI assembly name | NCBI assembly status | Submission date | Submitter organization | contig N50 (bp) | scaffold N50 (bp) |
|---|---|---|---|---|---|---|---|---|---|---|---|---|---|
| HLvanVane1A | Vanellus vanellus | Northern lapwing | Tringa vanellus | 100859 | Aves; Neognathae; Neo | GCA_965231255.1 | NCBI | bVanVan1.hap1.1 | Chromosome | 28.03.25 | WELLCOME SANGER INST | 1930563 | 82789932 |
| HLvidCha1 | Vidua chalybeata | Village indigobird | | 81927 | Aves; Neognathae; Neo | GCA_013398495.1 | NCBI | ASM1339849v1 | Scaffold | 10.07.20 | B10K Consortium | 387567 | 916466 |
| HLvidCha2 | Vidua chalybeata | Village indigobird | | 81927 | Aves; Neognathae; Neo | GCA_026979565.1 | NCBI | bVidCha1 merged haplotype | Chromosome | 21.12.22 | Vertebrate Genomes Project | 15819291 | 72553174 |
| HLvidMac2 | Vidua macroura | Pin-tailed whydah | | 187451 | Aves; Neognathae; Neo | GCA_024509145.1 | NCBI | ASM2450914v1 | Chromosome | 03.08.22 | University of Missouri | 7488902 | 61801348 |
| HLvirAlt1 | Vireo altiloquus | black-whiskered vireo | | 34956 | Aves; Neognathae; Neo | GCA_013396875.1 | NCBI | ASM1339687v1 | Scaffold | 10.07.20 | B10K Consortium | 121572 | 668056 |
| HLvulGryp1 | Vultur gryphus | Andean condor | Sarcoramphus gryp | 8924 | Aves; Neognathae; Neo | GCA_039700855.2 | NCBI | bVulGry1 | Chromosome | 07.05.25 | University of Buenos Aires | 21673 | 84949164 |
| HLwilVidu2 | Willisornis vidua | Xingu scale-backed antbird | Hypocnemis vidua | 1566151 | Aves; Neognathae; Neo | GCA_045364795.1 | NCBI | bWilVid1 haplotype 1 | Chromosome | 02.12.24 | Genomics of Brazilian Biodiv | 4357226 | 68492996 |
| HLwilVidNig1 | Willisornis vidua nigrigula | Xingu scale-backed antbird | Hylophylax poecilo | 1676003 | Aves; Neognathae; Neo | GCA_021164005.1 | NCBI | ASM2116400v1 | Scaffold | 10.12.21 | University of Toronto | 132574 | 11614700 |
| HLxipEle1 | Xiphorhynchus elegans | elegant woodcreeper | Dendrornis elegans | 269412 | Aves; Neognathae; Neo | GCA_013401175.1 | NCBI | ASM1340117v1 | Scaffold | 10.07.20 | B10K Consortium | 62223 | 172271 |
| HLzapAtr1 | Zapornia atra | Henderson crake | | 2585822 | Aves; Neognathae; Neo | GCA_013400835.1 | NCBI | ASM1340083v1 | Scaffold | 10.07.20 | B10K Consortium | 44130 | 134191 |
| HLzapParv1 | Zapornia parva | Little crake | Porzana parva,Rall | 2861758 | Aves; Neognathae; Neo | GCA_045787165.1 | NCBI | ASM4578716v1 | Scaffold | 06.12.24 | Bird 10,000 Genomes (B10K | 161695 | 14172223 |
| HLzenMacr1A | Zenaida macroura | Mourning dove | Columba macroura | 47245 | Aves; Neognathae; Neo | GCA_059802415.1 | NCBI | bZenMac1.hap1 | Chromosome | 04.08.26 | Vertebrate Genomes Project | 23131870 | 78981422 |
| HLzenMelo1A | Zenaida meloda | Pacific dove | Columba meloda | 115710 | Aves; Neognathae; Neo | GCA_059801595.1 | NCBI | bZenMel1.hap1 | Chromosome | 04.08.26 | Vertebrate Genomes Project | 21056306 | 78834105 |
| HLzonAlbi2A | Zonotrichia albicollis | White-throated sparrow | Fringilla albicollis | 44394 | Aves; Neognathae; Neo | GCF_047830755.1 | NCBI | bZonAlb1.hap1 | Chromosome | 18.02.25 | Vertebrate Genomes Project | 17147933 | 64429512 |
| zonAlb1 | Zonotrichia albicollis | white-throated sparrow | | 44394 | Aves; Neognathae; Neo | GCF_000385455.1 | NCBI | Zonotrichia_albicollis-1.0.1 | Scaffold | 30.04.13 | White-throated sparrow cons | 112748 | 4866725 |
| HLzonCape1 | Zonotrichia capensis | Rufous-collared sparrow | Fringilla capensis | 44391 | Aves; Neognathae; Neo | GCA_045269165.1 | NCBI | RI_Zcap_1.0 | Chromosome | 25.11.24 | The Roslin institute | 15476969 | 71112957 |
| HLzonLeu1 | Zonotrichia leucophrys gambel | white-crowned sparrow | | 257770 | Aves; Neognathae; Neo | GCF_028769735.1 | NCBI | RI_Zleu_2.0 | Chromosome | 27.12.23 | The Roslin institute | 14729340 | 71969017 |
| HLzosBor1 | Zosterops borbonicus | Reunion grey white eye | | 364589 | Aves; Neognathae; Neo | GCA_007252995.1 | NCBI | ZoBo_15179_v2.0 | Scaffold | 22.07.19 | University of Montpellier | 20903 | 1810786 |
| HLzosHyp1 | Zosterops hypoxanthus | Bismarck white eye | | 2485327 | Aves; Neognathae; Neo | GCA_013399795.1 | NCBI | ASM1339979v1 | Scaffold | 10.07.20 | B10K Consortium | 48044 | 306037 |
| HLzosJap1 | Zosterops japonicus | Japanese white-eye | Zosterops japonica | 36299 | Aves; Neognathae; Neo | GCA_017612475.1 | NCBI | CCG_JAWE_1.0 | Scaffold | 29.03.21 | Smithsonian Institution | 38076 | 9685185 |
| HLzosLate2A | Zosterops lateralis | Silver-eye | Sylvia lateralis | 43581 | Aves; Neognathae; Neo | GCA_965231275.1 | NCBI | bZosLat1.hap1.1 | Chromosome | 28.03.25 | WELLCOME SANGER INST | 3151134 | 73228557 |
| HLzosLat1 | Zosterops lateralis melanops | silver-eye | | 1220523 | Aves; Neognathae; Neo | GCA_001281735.1 | NCBI | ASM128173v1 | Scaffold | 14.09.15 | Imperial College London | 34514 | 3581248 |
| HLzosPal1 | Zosterops pallidus | pale white-eye | | 43580 | Aves; Neognathae; Neo | GCA_007556475.1 | NCBI | ZoPa_MNHNZO2015-572_v | Scaffold | 26.07.19 | University of Montpellier | 26333 | 379821 |

### Supplementary Table 8: Bird genomes aligned to the zebra finch T2T assembly.

The reference species is in bold.

| Assembly name | Species | Common name | Other species names | Species Taxonomy ID | Taxonomic Lineage | NCBI accession | Source of assembly | NCBI assembly name | NCBI assembly status | Submission date | Submitter organization | contig N50 (bp) | scaffold N50 (bp) |
|---|---|---|---|---|---|---|---|---|---|---|---|---|---|

### Supplementary Table 8: Bird genomes aligned to the zebra finch T2T assembly.

The reference species is in bold.

| Assembly name | Species | Common name | Other species names | Species Taxonomy ID | Taxonomic Lineage | NCBI accession | Source of assembly | NCBI assembly name | NCBI assembly status | Submission date | Submitter organization | contig N50 (bp) | scaffold N50 (bp) |
|---|---|---|---|---|---|---|---|---|---|---|---|---|---|

### Supplementary Table 8: Bird genomes aligned to the zebra finch T2T assembly.

The reference species is in bold.

| Assembly name | Species | Common name | Other species names | Species Taxonomy ID | Taxonomic Lineage | NCBI accession | Source of assembly | NCBI assembly name | NCBI assembly status | Submission date | Submitter organization | contig N50 (bp) | scaffold N50 (bp) |
|---|---|---|---|---|---|---|---|---|---|---|---|---|---|

### Supplementary Table 9: Turtle genomes aligned to the Chinese soft-shelled turtle T2T assembly.

The reference species is in bold.

| Assembly name | Species | Common name | Other species names | Species Taxonomy ID | Taxonomic Lineage | NCBI accession | Source of assembly | NCBI assembly name | NCBI assembly status | Submission date | Submitter organization | contig N50 (bp) | scaffold N50 (bp) |
|---|---|---|---|---|---|---|---|---|---|---|---|---|---|
| HLactMarm2 | Actinemys marmorata | Northwestern pond turtle | Emys marmorata,C | 335395 | Sauropsida; Sauria; Arc | GCA_022086475.1 | NCBI | rActMar1.p | Scaffold | 09.02.22 | UCLA | 75081387 | 146229595 |
| HLactPall1 | Actinemys pallida | Southwestern pond turtle | Clemmys marmora | 1485138 | Sauropsida; Sauria; Arc | GCA_023634205.1 | NCBI | rActPal1.0.p | Scaffold | 01.06.22 | UCLA | 93983910 | 140349533 |
| HLaldGiga1 | Aldabrachelys gigantea | Aldabra giant tortoise | Geochelone gigant | 167804 | Sauropsida; Sauria; Arc | GCA_026122505.1 | NCBI | AldGig_1.0 | Chromosome | 15.11.22 | University of Zurich | 58656949 | 148569599 |
| HLaldGiga2 | Aldabrachelys gigantea | Aldabra giant tortoise | Dipsochelys dussu | 167804 | Sauropsida; Sauria; Arc | GCA_062014815.1 | NCBI | Jon_AldaGiga_v1.0 | Scaffold | 02.10.26 | Igenbio, Inc | 113428397 | 138728499 |
| HLapaSpin2 | Apalone spinifera | Spiny softshell turtle | spiny softshell,Trion | 55534 | Sauropsida; Sauria; Arc | GCA_030068395.2 | NCBI | ASM3006839v2 | Chromosome | 20.05.25 | Iowa State University | 14642 | 120034057 |
| HLapaSpin3 | Apalone spinifera | Spiny softshell turtle | Trionyx spiniferus,s | 55534 | Sauropsida; Sauria; Arc | GCA_055691355.1 | NCBI | ASM5569135v1 | Chromosome | 05.03.26 | Anhui normal university | 79167384 | 133328498 |
| HLcarCare1A | Caretta caretta | Loggerhead turtle | Testudo caretta,log | 8467 | Sauropsida; Sauria; Arc | GCF_965140235.1 | NCBI | rCarCar1.hap1 | Chromosome | 13.02.25 | Vertebrate Genomes Project | 124322749 | 137541926 |
| HLcarInsc4 | Carettochelys insculpta | Pitted-shelled turtle | | 44489 | Sauropsida; Sauria; Arc | GCF_033958435.1 | NCBI | ASM3395843v1 | Chromosome | 27.11.23 | Northwestern Polytechnical | 126464372 | 130115908 |
| HLchePar1 | Chelodina parkeri | Parkers snake-necked turtle | Macrochelodina pa | 571342 | Sauropsida; Sauria; Arc | MPI-CBG | MPI-CBG | | | 28.03.21 | | 46528440 | 120435958 |
| HLcheMyd3 | Chelonia mydas | Green sea turtle | green seaturtle,Che | 8469 | Sauropsida; Sauria; Arc | GCF_015237465.2 | NCBI | rCheMyd1.pri.v2 | Chromosome | 15.07.21 | Vertebrate Genomes Project | 39415510 | 134428053 |
| HLcheAbi1 | Chelonoidis abingdonii | Abingdon island giant tortoise | Chelonoidis nigra a | 106734 | Sauropsida; Sauria; Arc | GCF_003597395.1 | NCBI | ASM359739v1 | Scaffold | 25.09.18 | Universidad de Oviedo | 73186 | 1277207 |
| HLcheSerp3 | Chelydra serpentina | Common snapping turtle | snapping turtle,Tes | 8475 | Sauropsida; Sauria; Arc | GCA_037349315.2 | NCBI | rCheSer1_p1.2 | Scaffold | 18.07.25 | Canada's national platform f | 49649935 | 138873281 |
| HLchiChit1 | Chitra chitra | Asian narrow-headed softshell turtle | | 171799 | Sauropsida; Sauria; Arc | GCA_052575445.1 | NCBI | rChiChi1.pri | Chromosome | 12.09.25 | Vertebrate Genomes Project | 78634236 | 131477372 |
| HLchrPictBel5 | Chrysemys picta bellii | Western painted turtle | Chrysemys picta su | 8478 | Sauropsida; Sauria; Arc | GCF_011386835.1 | NCBI | ASM1138683v2 | Chromosome | 08.09.23 | St. Louis University | 13370154 | 133555881 |
| HLchrPictMar5 | Chrysemys picta marginata | Midland painted turtle | Trachemys picta,Te | 391339 | Sauropsida; Sauria; Arc | GCA_037418315.2 | NCBI | rChrPic1_p1.2 | Chromosome | 18.08.25 | Canada's Genomic Enterpris | 51334297 | 146520651 |
| HLcleGutt1 | Clemmys guttata | Spotted turtle | Testudo guttata | 85608 | Sauropsida; Sauria; Arc | GCA_040208395.2 | NCBI | rCleGut1_p1.2 | Scaffold | 24.07.25 | Canada's national platform f | 108421626 | 147840555 |
| HLcuoAmb1 | Cuora amboinensis | Amboina box turtle | | 74909 | Sauropsida; Sauria; Arc | GCA_004028625.2 | NCBI | ASM402862v2 | Scaffold | 22.03.19 | McDonnell Genome Institute | 47152 | 247606 |
| HLcuoMcc1 | Cuora mccordi | McCords box turtle | | 241437 | Sauropsida; Sauria; Arc | GCA_003846335.1 | NCBI | ASM384633v1 | Scaffold | 28.11.18 | McDonnell Genome Institute | 74338 | 32628679 |
| HLdeiRetiMia1 | Deirochelys reticularia miaria | Western chicken turtle | Testudo reticularia | 2804327 | Sauropsida; Sauria; Arc | GCA_048301635.1 | NCBI | ASM4830163v1 | Contig | 03.03.25 | Purdue University | 83018800 | 83018800 |
| HLderMaw2 | Dermatemys mawii | Hickatee | | 55550 | Sauropsida; Sauria; Arc | GCA_007922305.1 | NCBI | Dermatemys_mawii-1.0 | Scaffold | 05.08.19 | McDonnell Genome Institute | 183958 | 34365009 |
| HLderMawi3A | Dermatemys mawii | Hickatee | | 55550 | Sauropsida; Sauria; Arc | GCA_054099655.1 | NCBI | rDerMaw1.hap1 | Chromosome | 18.12.25 | Vertebrate Genomes Project | 57121583 | 112986257 |
| HLderCor2 | Dermochelys coriacea | leatherback sea turtle | Testudo coriacea | 27794 | Sauropsida; Sauria; Arc | GCF_009764565.3 | NCBI | rDerCor1.pri.v4 | Chromosome | 25.08.21 | G10K | 7029801 | 137568771 |
| HLelsNov1A | Elseya novaeguineae | New Guinea snapping turtle | Myuchelys novaegu | 904238 | Sauropsida; Sauria; Arc | MPI-CBG | MPI-CBG | | | 10.10.22 | | 36337756 | 122738801 |
| HLelsNov1B | Elseya novaeguineae | New Guinea snapping turtle | Platemys novae-gu | 904238 | Sauropsida; Sauria; Arc | MPI-CBG | MPI-CBG | | | 31.10.22 | | 42328884 | 122474839 |
| HLemyBlan1 | Emydoidea blandingii | Blandings turtle | Cistudo blandingii,E | 85613 | Sauropsida; Sauria; Arc | GCA_036785055.1 | NCBI | rEmyBla1_p1.0 | Scaffold | 23.02.24 | Canada's Genomic Enterpris | 43111614 | 148530947 |
| HLemyMacqMac1 | Emydura macquarii macquarii | Murray river turtle | Emys macquaria m | 1129001 | Sauropsida; Sauria; Arc | GCF_026122565.2 | NCBI | CSIRO-AGI_Emac_v2 | Contig | 25.07.24 | CSIRO Applied Genomics In | 17066353 | 17066353 |
| HLemySub1 | Emydura subglobosa | Red-bellied short-necked turtle | Euchelymys subglo | 251359 | Sauropsida; Sauria; Arc | GCA_007922225.1 | NCBI | Emydura_subglobosa-1.0 | Scaffold | 05.08.19 | McDonnell Genome Institute | 350989 | 44759016 |
| HLemySubg2 | Emydura subglobosa | Red-bellied short-necked turtle | Euchelymys subglo | 251359 | Sauropsida; Sauria; Arc | GCA_054346155.1 | NCBI | ASM5434615v1 | Chromosome | 05.01.26 | Anhui normal university | 99727220 | 122085354 |
| HLemyOrbi1A | Emys orbicularis | European pond turtle | Testudo orbicularis | 82168 | Sauropsida; Sauria; Arc | GCF_028017835.1 | NCBI | rEmyOrb1.hap1 | Chromosome | 30.01.23 | Vertebrate Genomes Project | 91255289 | 146456333 |
| HLereImbr1A | Eretmochelys imbricata | Hawksbill sea turtle | hawksbill turtle,Tes | 27787 | Sauropsida; Sauria; Arc | GCF_965152235.1 | NCBI | rEreImb1.hap1 | Chromosome | 10.04.25 | Vertebrate Genomes Project | 80323000 | 136542973 |
| HLeryMad1 | Erymnochelys madagascariens | Madagascan big-headed turtle | Dumerilia madagas | 44520 | Sauropsida; Sauria; Arc | MPI-CBG | MPI-CBG | | | 28.03.21 | | 68097831 | 314632115 |
| HLglyInsc1 | Glyptemys insculpta | Wood turtle | Clemmys insculpta | 335392 | Sauropsida; Sauria; Arc | GCA_032172135.1 | NCBI | rGlyIns1_p1.0 | Scaffold | 28.09.23 | Canada's Genomic Enterpris | 95749198 | 144216551 |
| HLgopAga1 | Gopherus agassizii | Agassizs desert tortoise | Gopherus agassizi, | 38772 | Sauropsida; Sauria; Arc | GCA_002896415.1 | NCBI | ASM289641v1 | Scaffold | 24.01.18 | Arizona State University | 43735 | 228109 |
| HLgopEvg1 | Gopherus evgoodei | Goodes thornscrub tortoise | | 1825980 | Sauropsida; Sauria; Arc | GCF_007399415.2 | NCBI | rGopEvg1_v1.p | Chromosome | 25.07.19 | Vertebrate Genomes Project | 13026736 | 147425149 |
| HLgopFlav1 | Gopherus flavomarginatus | Mexican gopher tortoise | | 286002 | Sauropsida; Sauria; Arc | GCF_025201925.1 | NCBI | rGopFla2.mat.asm | Chromosome | 15.09.22 | Vertebrate Genomes Project | 6917139 | 162938067 |
| HLgraGeog1 | Graptemys geographica | Map turtle | Testudo geographic | 8481 | Sauropsida; Sauria; Arc | GCA_037349215.2 | NCBI | rGraGeo1_p1.2 | Chromosome | 18.07.25 | Canada's national platform f | 83656063 | 145729234 |
| HLhydTec1 | Hydromedusa tectifera | Argentine snake-necked turtle | | 61327 | Sauropsida; Sauria; Arc | MPI-CBG | MPI-CBG | | | 08.06.21 | | 63372439 | 118569001 |
| HLindElon1A | Indotestudo elongata | Elongated tortoise | Yellow-headed torto | 74920 | Sauropsida; Sauria; Arc | GCA_050000095.2 | NCBI | rIndElo1.hap1 | Chromosome | 19.08.25 | Vertebrate Genomes Project | 107311172 | 146925146 |
| HLlepKemp1A | Lepidochelys kempii | Atlantic ridley | Lepidochelys kemp | 8472 | Sauropsida; Sauria; Arc | GCA_965140285.1 | NCBI | rLepKem1.hap1 | Chromosome | 26.03.25 | Vertebrate Genomes Project | 52784435 | 136730895 |
| HLlepOliv1A | Lepidochelys olivacea | Pacific ridley | olive ridley sea turtl | 27788 | Sauropsida; Sauria; Arc | GCA_965140295.1 | NCBI | rLepOli2.hap1 | Chromosome | 13.02.25 | Vertebrate Genomes Project | 91320439 | 137258246 |
| HLmacSuwa1A | Macrochelys suwanniensis | Suwannee snapping turtle | | 3026461 | Sauropsida; Sauria; Arc | GCA_033296515.1 | NCBI | rMacSuw1.hap1 | Chromosome | 06.11.23 | Vertebrate Genomes Project | 43882550 | 139680232 |
| HLmalTerrCen2 | Malaclemys terrapin centrata | Diamondback terrapin | Testudo centrata,te | 1087311 | Sauropsida; Sauria; Arc | GCA_037113585.1 | NCBI | ASM3711358v1 | Chromosome | 13.03.24 | Hainan Normal University | 63948927 | 143749486 |
| HLmalTerrPil2A | Malaclemys terrapin pileata | Diamondback terrapin | terrapin,Emys pilea | 2991368 | Sauropsida; Sauria; Arc | GCF_027887155.1 | NCBI | rMalTer1.hap1 | Chromosome | 18.01.23 | Vertebrate Genomes Project | 75591180 | 144565223 |
| HLmauMuti1 | Mauremys mutica | Yellowpond turtle | Emys muticus,Geo | 74926 | Sauropsida; Sauria; Arc | GCF_020497125.1 | NCBI | ASM2049712v1 | Chromosome | 14.10.21 | Institute of Zoology, Guangd | 15010728 | 135065811 |
| HLmauRee1 | Mauremys reevesii | Reevess turtle | Chinemys reevesi,C | 260615 | Sauropsida; Sauria; Arc | GCF_016161935.1 | NCBI | ASM1616193v1 | Chromosome | 22.12.20 | Anhui normal university | 33352699 | 130473029 |
| HLmesTub1 | Mesoclemmys tuberculata | Tuberculate toadhead turtle | Batrachemys tuber | 904206 | Sauropsida; Sauria; Arc | GCA_007922155.1 | NCBI | Mesoclemmys_tuberculata-1 | Scaffold | 05.08.19 | McDonnell Genome Institute | 146430 | 46415247 |
| HLmyuGeor1 | Myuchelys georgesi | Bellinger river turtle | Wollumbinia george | 1041117 | Sauropsida; Sauria; Arc | GCA_040894355.2 | NCBI | rMyuGeo1.pri | Chromosome | 07.02.25 | The University of Sydney | 56181416 | 123447689 |
| HLnatDepr1A | Natator depressus | Flatback sea turtle | Australian flatback, | 27790 | Sauropsida; Sauria; Arc | GCF_965152275.1 | NCBI | rNatDep2.hap1 | Chromosome | 16.02.25 | Vertebrate Genomes Project | 77014821 | 134157645 |
| HLpalStei1 | Palea steindachneri | Wattle-necked softshell turtle | Trionyx steindachne | 161718 | Sauropsida; Sauria; Arc | GCA_054135685.1 | NCBI | ASM5413568v1 | Chromosome | 23.12.25 | Anhui normal university | 123794365 | 131416804 |
| HLpanTect1A | Pangshura tecta | Indian roofed turtle | Emys tecta,Kachug | 260642 | Sauropsida; Sauria; Arc | GCA_045781095.1 | NCBI | rPanTec1.hap1 | Chromosome | 06.12.24 | Vertebrate Genomes Project | 54152134 | 136649681 |
| HLpelCant1 | Pelochelys cantorii | Cantors giant softshell turtle | frog-faced softshell | 171793 | Sauropsida; Sauria; Arc | GCA_032595735.1 | NCBI | ASM3259573v1 | Chromosome | 12.10.23 | Pearl River Fisheries Resea | 41440143 | 120169148 |
| **HLpelSine3** | **Pelodiscus sinensis** | **Chinese soft-shelled turtle** | **Chinese softshell** | **13735** | **Sauropsida; Sauria; A** | **GCA_052426305.1** | **NCBI** | **ASM5242630v1** | **Complete Genom** | **03.09.25** | **Hunan Agricultural Univers** | **132537830** | **132537830** |
| HLpelSom1 | Pelomedusa somalica | Somali helmeted turtle | Pelomedusa sp. CK | 1488670 | Sauropsida; Sauria; Arc | MPI-CBG | MPI-CBG | | | 06.09.21 | | 65562768 | 217994614 |
| HLpelSubr1 | Pelomedusa subrufa | African helmeted turtle | Testudo subrufa,Pe | 44522 | Sauropsida; Sauria; Arc | GCA_044758295.1 | NCBI | ASM4475829v1 | Scaffold | 10.11.24 | Iridian Genomes | 11604 | 103230343 |
| HLpelDum1 | Peltocephalus dumerilianus | big-headed amazon river turtle | Peltocephalus dum | 329145 | Sauropsida; Sauria; Arc | MPI-CBG | MPI-CBG | | | 29.07.21 | | 56472560 | 389996799 |
| HLpelCas1 | Pelusios castaneus | West African mud turtle | Pelusios subniger c | 367368 | Sauropsida; Sauria; Arc | GCA_007922175.1 | NCBI | Pelusios_castaneus-1.0 | Scaffold | 01.08.19 | McDonnell Genome Institute | 74864 | 14055032 |
| HLplaMeg1 | Platysternon megacephalum | big-headed turtle | Platysternon macro | 55544 | Sauropsida; Sauria; Arc | GCA_003942145.1 | NCBI | ASM394214v1 | Scaffold | 12.12.18 | Novogene | 213602 | 7221511 |
| HLplaMega2A | Platysternon megacephalum | Big-headed turtle | Platysternon macro | 55544 | Sauropsida; Sauria; Arc | GCA_057946115.1 | NCBI | rPlaMeg1.hap1 | Chromosome | 04.06.26 | Vertebrate Genomes Project | 72833130 | 144819021 |
| HLpodExpa2A | Podocnemis expansa | Arrau turtle | Emys expansa | 44507 | Sauropsida; Sauria; Arc | GCA_045364815.1 | NCBI | rPodExp1 haplotype 2 | Chromosome | 02.12.24 | Genomics of Brazilian Biodiv | 24087131 | 300517188 |

### Supplementary Table 9: Turtle genomes aligned to the Chinese soft-shelled turtle T2T assembly.

The reference species is in bold.

| Assembly name | Species | Common name | Other species names | Species Taxonomy ID | Taxonomic Lineage | NCBI accession | Source of assembly | NCBI assembly name | NCBI assembly status | Submission date | Submitter organization | contig N50 (bp) | scaffold N50 (bp) |
|---|---|---|---|---|---|---|---|---|---|---|---|---|---|
| HLpodExpa2B | Podocnemis expansa | Arrau turtle | Emys expansa | 44507 | Sauropsida; Sauria; Arc | GCA_045364785.1 | NCBI | rPodExp1 haplotype 1 | Chromosome | 02.12.24 | Genomics of Brazilian Biodiv | 21396530 | 300404079 |
| HLpodUni1 | Podocnemis unifilis | yellow-spotted Amazon River turtl | yellow-headed side | 227871 | Sauropsida; Sauria; Arc | GCA_050000005.2 | MPI-CBG | | | 18.06.21 | | 41959044 | 299507546 |
| HLrafSwi1 | Rafetus swinhoei | Swinhoes soft-shelled turtle | Oscaria swinhoei,R | 904230 | Sauropsida; Sauria; Arc | GCA_019425775.1 | NCBI | ASM1942577v1 | Chromosome | 30.07.21 | Center for Ecological and Er | 30963999 | 131976892 |
| HLrhiAreo1 | Rhinoclemmys areolata | Furrowed wood turtle | Emys areolata | 260652 | Sauropsida; Sauria; Arc | GCA_044758505.1 | NCBI | ASM4475850v1 | Scaffold | 10.11.24 | Iridian Genomes | 12160 | 117835617 |
| HLstaTrip1 | Staurotypus triporcatus | Mexican musk turtle | Terrapene triporcat | 55537 | Sauropsida; Sauria; Arc | GCA_044707075.1 | NCBI | ASM4470707v1 | Chromosome | 13.11.24 | Iowa State University | 16372 | 111335768 |
| HLsteOdor1 | Sternotherus odoratus | Common musk turtle | Testudo odorata,Ki | 142480 | Sauropsida; Sauria; Arc | GCA_032164245.1 | NCBI | rSteOdo2_p1.0 | Scaffold | 29.09.23 | Canada's Genomic Enterpris | 17031157 | 108345705 |
| HLterCarTri1 | Terrapene carolina triunguis | Three-toed box turtle | Terrapene triunguis | 2587831 | Sauropsida; Sauria; Arc | GCF_002925995.2 | NCBI | T_m_triunguis-2.0 | Scaffold | 21.09.18 | McDonnell Genome Institute | 76614 | 24249581 |
| HLtesGrae1 | Testudo graeca | Mediterranean spur-thighed tortoise | | 86975 | Sauropsida; Sauria; Arc | GCA_040782865.1 | NCBI | ASM4078286v1 | Chromosome | 19.07.24 | Miguel Hernandez University | 133608 | 130162285 |
| HLtraScrEle1 | Trachemys scripta elegans | red-eared slider turtle | dime-store turtle,Ch | 31138 | Sauropsida; Sauria; Arc | GCF_013100865.1 | NCBI | CAS_Tse_1.0 | Chromosome | 15.05.20 | California Academy of Scien | 204575 | 140411086 |
| HLtriTriu1 | Trionyx triunguis | African softshell turtle | | 101491 | Sauropsida; Sauria; Arc | GCA_977009205.1 | NCBI | rTriTgu1.1 | Chromosome | 19.10.25 | NBIS (National Bioinformatic | 80362655 | 137054899 |
| HLvijSilv1A | Vijayachelys silvatica | Cochin Forest cane turtle | Heosemys silvatica | 332089 | Sauropsida; Sauria; Arc | GCA_060712455.1 | NCBI | rVijSil1.1.hap1 | Chromosome | 01.09.26 | University of Copenhagen | 47898820 | 144247588 |

### Supplementary Table 9: Turtle genomes aligned to the Chinese soft-shelled turtle T2T assembly.

The reference species is in bold.

| Assembly name | Species | Common name | Other species names | Species Taxonomy ID | Taxonomic Lineage | NCBI accession | Source of assembly | NCBI assembly name | NCBI assembly status | Submission date | Submitter organization | contig N50 (bp) | scaffold N50 (bp) |
|---|---|---|---|---|---|---|---|---|---|---|---|---|---|

### Supplementary Table 9: Turtle genomes aligned to the Chinese soft-shelled turtle T2T assembly.

The reference species is in bold.

| Assembly name | Species | Common name | Other species names | Species Taxonomy ID | Taxonomic Lineage | NCBI accession | Source of assembly | NCBI assembly name | NCBI assembly status | Submission date | Submitter organization | contig N50 (bp) | scaffold N50 (bp) |
|---|---|---|---|---|---|---|---|---|---|---|---|---|---|

### Supplementary Table 9: Turtle genomes aligned to the Chinese soft-shelled turtle T2T assembly.

The reference species is in bold.

| Assembly name | Species | Common name | Other species names | Species Taxonomy ID | Taxonomic Lineage | NCBI accession | Source of assembly | NCBI assembly name | NCBI assembly status | Submission date | Submitter organization | contig N50 (bp) | scaffold N50 (bp) |
| --- | --- | --- | --- | --- | --- | --- | --- | --- | --- | --- | --- | --- | --- |

### Supplementary Table 9: Turtle genomes aligned to the Chinese soft-shelled turtle T2T assembly.

The reference species is in bold.

| Assembly name | Species | Common name | Other species names | Species Taxonomy ID | Taxonomic Lineage | NCBI accession | Source of assembly | NCBI assembly name | NCBI assembly status | Submission date | Submitter organization | contig N50 (bp) | scaffold N50 (bp) |
| --- | --- | --- | --- | --- | --- | --- | --- | --- | --- | --- | --- | --- | --- |

### Supplementary Table 9: Turtle genomes aligned to the Chinese soft-shelled turtle T2T assembly.

The reference species is in bold.

| Assembly name | Species | Common name | Other species names | Species Taxonomy ID | Taxonomic Lineage | NCBI accession | Source of assembly | NCBI assembly name | NCBI assembly status | Submission date | Submitter organization | contig N50 (bp) | scaffold N50 (bp) |
|---|---|---|---|---|---|---|---|---|---|---|---|---|---|

### Supplementary Table 9: Turtle genomes aligned to the Chinese soft-shelled turtle T2T assembly.

The reference species is in bold.

| Assembly name | Species | Common name | Other species names | Species Taxonomy ID | Taxonomic Lineage | NCBI accession | Source of assembly | NCBI assembly name | NCBI assembly status | Submission date | Submitter organization | contig N50 (bp) | scaffold N50 (bp) |
|---|---|---|---|---|---|---|---|---|---|---|---|---|---|

### Supplementary Table 9: Turtle genomes aligned to the Chinese soft-shelled turtle T2T assembly.

The reference species is in bold.

| Assembly name | Species | Common name | Other species names | Species Taxonomy ID | Taxonomic Lineage | NCBI accession | Source of assembly | NCBI assembly name | NCBI assembly status | Submission date | Submitter organization | contig N50 (bp) | scaffold N50 (bp) |
|---|---|---|---|---|---|---|---|---|---|---|---|---|---|

### Supplementary Table 9: Turtle genomes aligned to the Chinese soft-shelled turtle T2T assembly.

The reference species is in bold.

| Assembly name | Species | Common name | Other species names | Species Taxonomy ID | Taxonomic Lineage | NCBI accession | Source of assembly | NCBI assembly name | NCBI assembly status | Submission date | Submitter organization | contig N50 (bp) | scaffold N50 (bp) |
| --- | --- | --- | --- | --- | --- | --- | --- | --- | --- | --- | --- | --- | --- |

### Supplementary Table 9: Turtle genomes aligned to the Chinese soft-shelled turtle T2T assembly.

The reference species is in bold.

| Assembly name | Species | Common name | Other species names | Species Taxonomy ID | Taxonomic Lineage | NCBI accession | Source of assembly | NCBI assembly name | NCBI assembly status | Submission date | Submitter organization | contig N50 (bp) | scaffold N50 (bp) |
|---|---|---|---|---|---|---|---|---|---|---|---|---|---|

### Supplementary Table 9: Turtle genomes aligned to the Chinese soft-shelled turtle T2T assembly.

The reference species is in bold.

| Assembly name | Species | Common name | Other species names | Species Taxonomy ID | Taxonomic Lineage | NCBI accession | Source of assembly | NCBI assembly name | NCBI assembly status | Submission date | Submitter organization | contig N50 (bp) | scaffold N50 (bp) |
|---|---|---|---|---|---|---|---|---|---|---|---|---|---|

### Supplementary Table 9: Turtle genomes aligned to the Chinese soft-shelled turtle T2T assembly.

The reference species is in bold.

| Assembly name | Species | Common name | Other species names | Species Taxonomy ID | Taxonomic Lineage | NCBI accession | Source of assembly | NCBI assembly name | NCBI assembly status | Submission date | Submitter organization | contig N50 (bp) | scaffold N50 (bp) |
|---|---|---|---|---|---|---|---|---|---|---|---|---|---|

### Supplementary Table 9: Turtle genomes aligned to the Chinese soft-shelled turtle T2T assembly.

The reference species is in bold.

| Assembly name | Species | Common name | Other species names | Species Taxonomy ID | Taxonomic Lineage | NCBI accession | Source of assembly | NCBI assembly name | NCBI assembly status | Submission date | Submitter organization | contig N50 (bp) | scaffold N50 (bp) |
|---|---|---|---|---|---|---|---|---|---|---|---|---|---|

### Supplementary Table 9: Turtle genomes aligned to the Chinese soft-shelled turtle T2T assembly.

The reference species is in bold.

| Assembly name | Species | Common name | Other species names | Species Taxonomy ID | Taxonomic Lineage | NCBI accession | Source of assembly | NCBI assembly name | NCBI assembly status | Submission date | Submitter organization | contig N50 (bp) | scaffold N50 (bp) |
|---|---|---|---|---|---|---|---|---|---|---|---|---|---|

### Supplementary Table 9: Turtle genomes aligned to the Chinese soft-shelled turtle T2T assembly.

The reference species is in bold.

| Assembly name | Species | Common name | Other species names | Species Taxonomy ID | Taxonomic Lineage | NCBI accession | Source of assembly | NCBI assembly name | NCBI assembly status | Submission date | Submitter organization | contig N50 (bp) | scaffold N50 (bp) |
|---|---|---|---|---|---|---|---|---|---|---|---|---|---|

### Supplementary Table 9: Turtle genomes aligned to the Chinese soft-shelled turtle T2T assembly.

The reference species is in bold.

| Assembly name | Species | Common name | Other species names | Species Taxonomy ID | Taxonomic Lineage | NCBI accession | Source of assembly | NCBI assembly name | NCBI assembly status | Submission date | Submitter organization | contig N50 (bp) | scaffold N50 (bp) |
|---|---|---|---|---|---|---|---|---|---|---|---|---|---|

### Supplementary Table 9: Turtle genomes aligned to the Chinese soft-shelled turtle T2T assembly.

The reference species is in bold.

| Assembly name | Species | Common name | Other species names | Species Taxonomy ID | Taxonomic Lineage | NCBI accession | Source of assembly | NCBI assembly name | NCBI assembly status | Submission date | Submitter organization | contig N50 (bp) | scaffold N50 (bp) |
| --- | --- | --- | --- | --- | --- | --- | --- | --- | --- | --- | --- | --- | --- |

### Supplementary Table 9: Turtle genomes aligned to the Chinese soft-shelled turtle T2T assembly.

The reference species is in bold.

| Assembly name | Species | Common name | Other species names | Species Taxonomy ID | Taxonomic Lineage | NCBI accession | Source of assembly | NCBI assembly name | NCBI assembly status | Submission date | Submitter organization | contig N50 (bp) | scaffold N50 (bp) |
|---|---|---|---|---|---|---|---|---|---|---|---|---|---|

### Supplementary Table 9: Turtle genomes aligned to the Chinese soft-shelled turtle T2T assembly.

The reference species is in bold.

| Assembly name | Species | Common name | Other species names | Species Taxonomy ID | Taxonomic Lineage | NCBI accession | Source of assembly | NCBI assembly name | NCBI assembly status | Submission date | Submitter organization | contig N50 (bp) | scaffold N50 (bp) |
|---|---|---|---|---|---|---|---|---|---|---|---|---|---|

### Supplementary Table 9: Turtle genomes aligned to the Chinese soft-shelled turtle T2T assembly.

The reference species is in bold.

| Assembly name | Species | Common name | Other species names | Species Taxonomy ID | Taxonomic Lineage | NCBI accession | Source of assembly | NCBI assembly name | NCBI assembly status | Submission date | Submitter organization | contig N50 (bp) | scaffold N50 (bp) |
|---|---|---|---|---|---|---|---|---|---|---|---|---|---|

### Supplementary Table 10: Fish genomes aligned to the medaka T2T assembly.

The reference species is in bold.

| Assembly name | Species | Common name | Other species names | Species Taxonomy ID | Taxonomic Lineage | NCBI accession | Source of assembly | NCBI assembly name | NCBI assembly status | Submission date | Submitter organization | contig N50 (bp) | scaffold N50 (bp) |
|---|---|---|---|---|---|---|---|---|---|---|---|---|---|
| HLFabrBram1 | Abramis brama | Common bream | bream,Cyprinus bra | 38527 | Actinopterygii; Actinopte | GCF_963993115.1 | NCBI | fAbrBra2.1 | Chromosome | 16.03.24 | WELLCOME SANGER INST | 3478172 | 42794514 |
| HLFacaPoly1 | Acanthochromis polyacanthus | Spiny chromis | Acanthochromis po | 80966 | Actinopterygii; Actinopte | GCF_021347895.1 | NCBI | KAUST_Apoly_ChrSc | Chromosome | 11.01.22 | King Abdullah University of S | 5524274 | 41709588 |
| HLFacrFasc1 | Acrossocheilus fasciatus | Striped smoothlipped barb | Crossochilus fascia | 356809 | Actinopterygii; Actinopte | GCA_036784905.1 | NCBI | ASM3678490v1 | Chromosome | 23.02.24 | Shanghai Ocean University | 32348965 | 33862838 |
| HLFacrKrey1 | Acrossocheilus kreyenbergii | Kreyenbergs smoothlipped barb | Gymnostomus krey | 1539280 | Actinopterygii; Actinopte | GCA_057711955.1 | NCBI | ASM5771195v1 | Chromosome | 22.05.26 | Shanghai Ocean University | 34903481 | 34924622 |
| HLFacrPara1 | Acrossocheilus parallens | Lined smoothlipped barb | Barbus parallens | 356812 | Actinopterygii; Actinopte | GCA_057233245.1 | NCBI | AP_female_v1.0 | Chromosome | 06.05.26 | Shanghai Ocean University | 34206676 | 35031112 |
| HLFacrWenc1 | Acrossocheilus wenchowensis | Wenzhou smoothlipped barb | | 1279364 | Actinopterygii; Actinopte | GCA_054650785.1 | NCBI | Awe_hap2_v1.0 | Chromosome | 22.01.26 | Freshwater Fisheries Resea | 31072192 | 33986604 |
| HLFacrYunn1 | Acrossocheilus yunnanensis | Yunnan smoothlipped barb | Barbus yunnanens | 75336 | Actinopterygii; Actinopte | GCA_056135345.1 | NCBI | ASM5613534v1 | Chromosome | 16.03.26 | The Southwest University | 22203992 | 37230296 |
| HLFalbGloss1 | Albula glossodonta | Roundjaw bonefish | Argentina glossodo | 121402 | Actinopterygii; Actinopte | GCA_019788955.1 | NCBI | BYU_Aglo_1.0 | Scaffold | 27.08.21 | Brigham Young University | 3575230 | 7972964 |
| HLFalbGore1 | Albula goreensis | West African Bonefish | | 1534307 | Actinopterygii; Actinopte | GCA_022829145.1 | NCBI | AGOR_1.0 | Chromosome | 08.04.22 | GenoFish | 17514905 | 39075509 |
| HLFalbAlbu1 | Alburnus alburnus | Bleak | Cyprinus alburnus | 54556 | Actinopterygii; Actinopte | GCA_964188515.1 | NCBI | fAlbAlb.hap1 | Chromosome | 23.06.24 | Leibniz Institute for Zoo and | 7572294 | 38752591 |
| HLFaldAffi1 | Aldrovandia affinis | Gilberts halosaur | Halosaurus affinis | 143900 | Actinopterygii; Actinopte | GCA_029706075.1 | NCBI | AAFF_1.1 | Scaffold | 12.04.23 | GenoFish | 2000165 | 3835462 |
| HLFammDubi1 | Ammodytes dubius | Northern sand lance | | 1266862 | Actinopterygii; Actinopte | GCA_026122265.1 | NCBI | UConn_ADub_2022 | Chromosome | 15.11.22 | University of Connecticut | 3578647 | 31318865 |
| HLFammMari1 | Ammodytes marinus | Lesser sand-eel | | 146480 | Actinopterygii; Actinopte | GCA_949987685.1 | NCBI | fAmmMar1.1 | Chromosome | 03.05.23 | WELLCOME SANGER INST | 2041615 | 31846471 |
| HLFampCitr1 | Amphilophus citrinellus | Midas cichlid | red devil cichlid,He | 61819 | Actinopterygii; Actinopte | GCA_013435755.1 | NCBI | ASM1343575v1 | Chromosome | 23.07.20 | Max Planck Institute of Mole | 3839513 | 37146573 |
| HLFampClar1 | Amphiprion clarkii | Yellowtail clownfish | Anthias clarkii | 80970 | Actinopterygii; Actinopte | GCA_027123335.1 | NCBI | OIST_Acla_v1 | Chromosome | 21.12.22 | Okinawa Institute of Science | 1159304 | 36694648 |
| HLFampOcel1 | Amphiprion ocellaris | Clown anemonefish | Amphiprion ocellari | 80972 | Actinopterygii; Actinopte | GCF_022539595.1 | NCBI | ASM2253959v1 | Chromosome | 10.03.22 | Okinawa Institute of Science | 812338 | 36880113 |
| HLFampPerc1 | Amphiprion percula | Orange clownfish | Picasso clownfish,L | 161767 | Actinopterygii; Actinopte | GCA_003047355.2 | NCBI | Nemo_v1.1 | Chromosome | 28.11.18 | King Abdullah University of S | 3123421 | 38416550 |
| HLFanaTest1 | Anabas testudineus | Climbing perch | Amphiprion testudin | 64144 | Actinopterygii; Actinopte | GCA_900324465.3 | NCBI | fAnaTes1.3 | Chromosome | 24.04.21 | Wellcome Sanger Institute | 7055436 | 25063394 |
| HLFanaAnab1 | Anableps anableps | Largescale foureyes | Cobitis anableps,fo | 195821 | Actinopterygii; Actinopte | GCA_014839685.1 | NCBI | fAnaAna1.pri | Chromosome | 02.10.20 | Vertebrate Genomes Project | 17460000 | 39321252 |
| HLFanaHisp1 | Anaecypris hispanica | Spanish minnowcarp | Phoxinus hispanicu | 71183 | Actinopterygii; Actinopte | GCA_964187705.1 | NCBI | fAnaHis.hap1 | Chromosome | 18.06.24 | Leibniz Institute for Zoo and | 4199513 | 38642748 |
| HLangAng0 | Anguilla anguilla | European eel | Muraena anguilla,E | 7936 | Actinopterygii; Actinopte | GCF_013347855.1 | NCBI | fAngAng1.pri | Chromosome | 18.06.20 | Vertebrate Genomes Project | 5114673 | 57205429 |
| HLFangAust1 | Anguilla australis | Australian shortfin eel | Australian eel | 7940 | Actinopterygii; Actinopte | GCA_041147035.1 | NCBI | CSIRO-AGI_Aaus_v1 | Contig | 08.08.24 | CSIRO Applied Genomics In | 5937 | 5937 |
| HLFangBicPac2 | Anguilla bicolor pacifica | Indian short-finned eel | Indonesian shortfin | 61126 | Actinopterygii; Actinopte | GCA_039654925.2 | NCBI | AngPac_1 | Chromosome | 14.06.24 | ChungAng University | 16884858 | 61071980 |
| HLFangJapo4 | Anguilla japonica | Japanese eel | | 7937 | Actinopterygii; Actinopte | GCA_050084885.1 | NCBI | ASM5008488v1 | Chromosome | 01.05.25 | Institute of Information Scien | 328041 | 68637738 |
| HLangJap2 | Anguilla japonica | Japanese eel | | 7937 | Actinopterygii; Actinopte | GCA_916313395.1 | NCBI | AJA001 | Scaffold | 29.09.21 | INSTITUTE OF INFORMATI | 31041 | 1431534 |
| HLangJap3 | Anguilla japonica | Japanese eel | | 7937 | Actinopterygii; Actinopte | GCA_025169545.1 | NCBI | ASM2516954v1 | Chromosome | 14.09.22 | Hong Kong Baptist Universit | 21484275 | 58706456 |
| angJap1 | Anguilla japonica | Japanese eel | | 7937 | Actinopterygii; Actinopte | GCA_000470695.1 | NCBI | japanese_eel_genome_v1_2 | Scaffold | 18.03.14 | ZF-screens B.V. | 3215 | 52849 |
| HLangMar1 | Anguilla marmorata | giant mottled eel | marbled eel | 7939 | Actinopterygii; Actinopte | GCA_901111315.1 | NCBI | Anguilla_marmorata_assembl | Scaffold | 10.02.20 | CEES | 16529 | 64942 |
| HLangMeg1 | Anguilla megastoma | Polynesian longfinned eel | | 86963 | Actinopterygii; Actinopte | GCA_901111305.1 | NCBI | Anguilla_megastoma_assem | Scaffold | 10.02.20 | CEES | 14572 | 61910 |
| HLangObs1 | Anguilla obscura | Pacific shortfinned eel | | 86964 | Actinopterygii; Actinopte | GCA_901111295.1 | NCBI | Anguilla_obscura_assembly | Scaffold | 10.02.20 | CEES | 12681 | 54849 |
| HLFangRos2 | Anguilla rostrata | American eel | Muraena rostrata | 7938 | Actinopterygii; Actinopte | GCF_018555375.3 | NCBI | ASM1855537v3 | Chromosome | 04.03.24 | Laval University | 5074093 | 56672075 |
| HLangRos1 | Anguilla rostrata | American eel | Muraena rostrata | 7938 | Actinopterygii; Actinopte | GCA_018555375.2 | NCBI | ASM1855537v1.1 | Chromosome | 28.05.21 | Laval University | 5018377 | 56608776 |
| HLFaniMedi1 | Anisarchus medius | Stout eelblenny | Lumpenus medius, | 980385 | Actinopterygii; Actinopte | GCA_046127435.1 | NCBI | ASM4612743v1 | Chromosome | 17.12.24 | Fujian Agriculture and Fores | 11045112 | 30207471 |
| HLFanoFimb1 | Anoplopoma fimbria | Sablefish | Gadus fimbria | 229290 | Actinopterygii; Actinopte | GCF_027596085.1 | NCBI | Afim_UVic_2022 | Chromosome | 16.02.23 | University of Victoria | 2569385 | 26734982 |
| HLFantMacu1 | Antennarius maculatus | Warty frogfish | Phymatophryne ma | 882753 | Actinopterygii; Actinopte | GCA_013358685.2 | NCBI | fAntMac1.pri | Chromosome | 01.04.26 | Vertebrate Genomes Project | 10114706 | 22928215 |
| HLFantAnth1 | Anthias anthias | Swallowtail seaperch | Labrus anthias | 327821 | Actinopterygii; Actinopte | GCA_964269795.2 | NCBI | fAntAnt1.2 | Chromosome | 09.11.24 | Genoscope CEA | 17256112 | 34740752 |
| HLFapeQuad1 | Apeltes quadracus | Fourspine stickleback | Gasterosteus quad | 240154 | Actinopterygii; Actinopte | GCA_021346845.1 | NCBI | UniBe_ApeQuad_1.0 | Chromosome | 03.01.22 | University of Bern | 5710868 | 18096870 |
| HLFaplLine1A | Aplocheilus lineatus | Striped panchax | Panchax lineatum | 52580 | Actinopterygii; Actinopte | GCA_058223795.1 | NCBI | fAplLin1.hap1 | Chromosome | 16.06.26 | Vertebrate Genomes Project | 18542113 | 25232947 |
| HLFapoImbe1 | Apogon imberbis | Cardinalfish | Mullus imberbis,kin | 357811 | Actinopterygii; Actinopte | GCA_964211915.2 | NCBI | fApoImb1.1 | Chromosome | 15.11.24 | Genoscope CEA | 40310727 | 40310727 |
| HLFarcCent1 | Archocentrus centrarchus | Flier cichlid | Cichlasoma centrar | 63155 | Actinopterygii; Actinopte | GCF_007364275.1 | NCBI | fArcCen1 | Chromosome | 01.08.19 | Vertebrate Genomes Project | 2146538 | 35590001 |
| HLFaspLati1 | Aspiorhynchus laticeps | Bighead schizothoracin | Ptychobarbus latice | 748366 | Actinopterygii; Actinopte | GCA_023376895.1 | NCBI | ASM2337689v1 | Chromosome | 17.05.22 | Institute of Oceanology, Chin | 611818 | 42708391 |
| astCal1 | Astatotilapia calliptera | eastern happy | Haplochromis callip | 8154 | Actinopterygii; Actinopte | GCA_900246225.1 | NCBI | fAstCal1.1 | Scaffold | 17.01.18 | SC | 4533513 | 12523454 |
| astMex1 | Astyanax mexicanus | Mexican tetra | blind cave fish | 7994 | Actinopterygii; Actinopte | GCF_000372685.1 | NCBI | Astyanax_mexicanus-1.0.2 | Scaffold | 23.04.13 | Aquatic Genome Models | 14739 | 1775308 |
| HLFaulMacu1 | Aulostomus maculatus | Trumpetfish | | 150449 | Actinopterygii; Actinopte | GCA_048301465.1 | NCBI | ASM4830146v1 | Chromosome | 03.03.25 | University of Copenhagen | 6127553 | 28137510 |
| HLFbarBarb1 | Barbatula barbatula | Stone loach | Cobitis barbatula,N | 135647 | Actinopterygii; Actinopte | GCF_947034865.1 | NCBI | fBarBar1.1 | Chromosome | 07.10.22 | WELLCOME SANGER INST | 2654543 | 24423978 |
| HLFbarSemi1 | Barbodes semifasciolatus | Chinese gold barb | Barbus semifasciol | 319323 | Actinopterygii; Actinopte | GCA_049639485.1 | NCBI | ASM4963948v1 | Chromosome | 15.04.25 | Chinese Academy of Fishery | 26458349 | 30708761 |
| HLFbarBarbu1 | Barbus barbus | Barbel | Cyprinus barbus | 40830 | Actinopterygii; Actinopte | GCF_936440315.1 | NCBI | fBarBab1.1 | Chromosome | 03.05.22 | WELLCOME SANGER INST | 22843665 | 31505967 |
| HLFbasSpet1 | Bassozetus sp. 2 HX-2024 | cusk eel species two | | 3239379 | Actinopterygii; Actinopte | GCA_048564805.1 | NCBI | ASM4856480v1 | Chromosome | 12.03.25 | IDSSE | 11401552 | 30310941 |
| HLFbeaKwei1 | Beaufortia kweichowensis | Guizhou hillstream loach | Gastromyzon lever | 241442 | Actinopterygii; Actinopte | GCA_019155185.1 | NCBI | ASM1915518v1 | Chromosome | 07.07.21 | Institute of Hydrobiology | 5533578 | 17950327 |
| HLbetSpl1 | Betta splendens | Siamese fighting fish | | 158456 | Actinopterygii; Actinopte | GCF_900634795.4 | NCBI | fBetSpl5.4 | Chromosome | 10.03.23 | Wellcome Sanger Institute | 2574972 | 19821211 |
| HLFbleOce1 | Blennius ocellaris | Butterfly blenny | | 195075 | Actinopterygii; Actinopte | GCA_963422515.1 | NCBI | fBleOce1.1 | Chromosome | 13.09.23 | WELLCOME SANGER INST | 1116256 | 29635927 |
| HLFbosSine1 | Bostrychus sinensis | Four-eyed sleeper | Bostrichthys sinens | 86224 | Actinopterygii; Actinopte | GCA_020698575.1 | NCBI | ASM2069857v1 | Chromosome | 02.11.21 | Zhejiang Ocean University | 28280916 | 39188678 |
| HLFbugLute1 | Buglossidium luteum | Solenette | Monochirus luteus, | 90071 | Actinopterygii; Actinopte | GCA_978045355.1 | NCBI | fBugLut1.1 | Chromosome | 01.03.26 | WELLCOME SANGER INST | 2556000 | 23997908 |
| HLFcalLyra1A | Callionymus lyra | Dragonet | | 34785 | Actinopterygii; Actinopte | GCF_982586985.1 | NCBI | fCalLyr1.hap1.1 | Chromosome | 27.04.26 | WELLCOME SANGER INST | 19142023 | 29613820 |
| HLFcanBarb1 | Candidia barbata | Lake Candidus dace | Zacco barbata,Zacc | 160765 | Actinopterygii; Actinopte | GCA_058219125.1 | NCBI | ASNTU_Cbar_v2 | Chromosome | 16.06.26 | Academia Sinica, Taiwan | 2080488 | 32960059 |
| HLFcarAura1 | Carassius auratus | Goldfish | Cyprinus auratus,C | 7957 | Actinopterygii; Actinopte | GCF_003368295.1 | NCBI | ASM336829v1 | Chromosome | 09.08.18 | National Institutes of Health | 821153 | 22763433 |
| HLFcarCara1 | Carassius carassius | Crucian carp | Cyprinus carassius | 217509 | Actinopterygii; Actinopte | GCF_963082965.1 | NCBI | fCarCar2.1 | Chromosome | 09.08.23 | WELLCOME SANGER INST | 3822391 | 32663704 |
| HLFcarCuvi1 | Carassius cuvieri | Japanese crucian carp | Carassius cuvieri c | 52617 | Actinopterygii; Actinopte | GCA_049309305.1 | NCBI | ASM4930930v1 | Chromosome | 05.04.25 | Institute of Hydrobiology, Ch | 9293763 | 30569300 |
| HLFcarGibe1 | Carassius gibelio | Prussian carp | Cyprinus gibelio,Pr | 101364 | Actinopterygii; Actinopte | GCF_023724105.1 | NCBI | carGib1.2-hapl.c | Chromosome | 16.06.22 | IGB Leibniz-Institute of Fres | 5134100 | 30677984 |

### Supplementary Table 10: Fish genomes aligned to the medaka T2T assembly.

The reference species is in bold.

| Assembly name | Species | Common name | Other species names | Species Taxonomy ID | Taxonomic Lineage | NCBI accession | Source of assembly | NCBI assembly name | NCBI assembly status | Submission date | Submitter organization | contig N50 (bp) | scaffold N50 (bp) |
|---|---|---|---|---|---|---|---|---|---|---|---|---|---|
| HLFcenStri1 | Centropristis striata | Black sea bass | Labrus striatus,blac | 184440 | Actinopterygii; Actinopte | GCF_030273125.1 | NCBI | C.striata_1.0 | Chromosome | 20.06.23 | Northeastern University | 9508883 | 39023748 |
| HLFcepSonn1 | Cephalopholis sonnerati | Tomato hind | Serranus sonnerati | 160708 | Actinopterygii; Actinopte | GCA_043388385.1 | NCBI | ASM4338838v1 | Complete Genome | 21.10.24 | Yellow Sea Fisheries Resea | 44092975 | 44092975 |
| HLFcepMacr1A | Cepola macrophthalma | Red bandfish | Ophidion macropht | 334382 | Actinopterygii; Actinopte | GCA_978015445.1 | NCBI | fCepMac1.hap1.1 | Chromosome | 01.02.26 | WELLCOME SANGER INST | 2130000 | 20268416 |
| HLFchaAcer1 | Chaenocephalus aceratus | Blackfin icefish | Chaenichthys acera | 36190 | Actinopterygii; Actinopte | GCA_023974075.1 | NCBI | KU_Ca_2.0 | Chromosome | 29.06.22 | Korea Polar Research Institu | 1500626 | 33456537 |
| HLFchaAuri1A | Chaetodon auriga | Threadfin butterflyfish | | 39042 | Actinopterygii; Actinopte | GCF_051107435.1 | NCBI | fChaAug3.hap1 | Chromosome | 26.06.25 | Vertebrate Genomes Project | 25954998 | 26948870 |
| HLFchaTrif1A | Chaetodon trifascialis | Chevron butterflyfish | | 109706 | Actinopterygii; Actinopte | GCF_039877785.1 | NCBI | fChaTrf1.hap1 | Chromosome | 29.05.24 | Vertebrate Genomes Project | 21327470 | 29139200 |
| HLFchaEsox1 | Champsocephalus esox | Pike icefish | Chaenichthys esox | 159716 | Actinopterygii; Actinopte | GCA_036324585.1 | NCBI | JC_Ceso_ftc_fv8 | Chromosome | 01.02.24 | University of Illinois at Urban | 2611138 | 43613322 |
| HLFchaGunn1 | Champsocephalus gunnari | Mackerel icefish | | 52237 | Actinopterygii; Actinopte | GCA_036324595.1 | NCBI | JC_Cgun_ftc_fv8 | Chromosome | 01.02.24 | University of Illinois at Urban | 3182242 | 44089792 |
| HLFchaArgu1 | Channa argus | Northern snakehead | snakehead,Ophioc | 215402 | Actinopterygii; Actinopte | GCF_033026475.1 | NCBI | Channa argus male v1.0 | Chromosome | 25.10.23 | Pearl River Fisheries Resea | 16561385 | 27733855 |
| HLFchaAsia1 | Channa asiatica | Small snakehead | Gymnotus asiaticus | 188929 | Actinopterygii; Actinopte | GCA_040939885.1 | NCBI | ASM4093988v1 | Chromosome | 29.07.24 | Wuhan Onemore-tech Co | 30602493 | 32140052 |
| HLFchaMacu1 | Channa maculata | Blotched snakehead | Ophiocephalus mac | 188791 | Actinopterygii; Actinopte | GCA_020496755.1 | NCBI | ASM2049675v1 | Chromosome | 14.10.21 | Chinese Academy of Scienc | 21727292 | 28367461 |
| HLFchaStri1 | Channa striata | Snakehead murrel | chevron snakehead | 64152 | Actinopterygii; Actinopte | GCA_033026295.1 | NCBI | C.striata _1.0 | Chromosome | 25.10.23 | Pearl River Fisheries Resea | 13087542 | 27363151 |
| HLFchaEryt1 | Chanodichthys erythropterus | Predatory carp | Cultrichthys erythro | 933992 | Actinopterygii; Actinopte | GCF_024489055.1 | NCBI | ASM2448905v1 | Chromosome | 29.07.22 | Qufu Normal University | 23286394 | 42399299 |
| HLFcheUndu1 | Cheilinus undulatus | Humphead wrasse | | 241271 | Actinopterygii; Actinopte | GCF_018320785.1 | NCBI | ASM1832078v1 | Chromosome | 12.05.21 | Shanghai Ocean University | 16477222 | 51466935 |
| HLFcheCucu1A | Chelidonichthys cuculus | Red gurnard | Aspitrigla cuculus,T | 426094 | Actinopterygii; Actinopte | GCA_971798655.1 | NCBI | fCheCuc1.hap1.1 | Chromosome | 13.09.25 | WELLCOME SANGER INST | 1526205 | 28143164 |
| HLFcheLuce1A | Chelidonichthys lucerna | Tub gurnard | Trigla lucerna,Chel | 2576622 | Actinopterygii; Actinopte | GCA_965644535.1 | NCBI | fCheLuc1.hap1.1 | Chromosome | 28.07.25 | WELLCOME SANGER INST | 3029067 | 27987963 |
| HLFcheSpin1 | Chelidonichthys spinosus | Red gurnard | Trigla spinosa | 450224 | Actinopterygii; Actinopte | GCA_029853015.1 | NCBI | ASM2985301v1 | Chromosome | 21.04.23 | Institute of Oceanology, Chin | 13767766 | 28108104 |
| HLFcheRost1 | Chelmon rostratus | Copperband butterflyfish | Chaetodon rostratu | 109905 | Actinopterygii; Actinopte | GCF_017976325.1 | NCBI | fCheRos1.pri | Chromosome | 15.04.21 | Vertebrate Genomes Project | 16959746 | 27778429 |
| HLFcheLabr1 | Chelon labrosus | Thicklip grey mullet | Mugil chelo,Chelon | 48171 | Actinopterygii; Actinopte | GCA_963514085.1 | NCBI | fCheLab1.1 | Chromosome | 29.09.23 | WELLCOME SANGER INST | 2544200 | 30303911 |
| HLFchoScho1 | Choerodon schoenleinii | Blackspot tuskfish | Cossyphus schoen | 241275 | Actinopterygii; Actinopte | GCA_047301625.1 | NCBI | ASM4730162v1 | Chromosome | 30.01.25 | Guangdong Ocean Universit | 37536982 | 38173469 |
| HLFchrGunt1 | Chromidotilapia guntheri | Guenthers mouthbrooder | Hemichromis gunth | 762751 | Actinopterygii; Actinopte | GCA_040805835.1 | NCBI | ASM4080583v1 | Chromosome | 22.07.24 | University of Maryland | 33939210 | 34972419 |
| HLFchrEos1 | Chrosomus eos | Northern redbelly dace | Phoxinus eos | 42663 | Actinopterygii; Actinopte | GCA_036326025.1 | NCBI | ASM3632602v1 | Chromosome | 05.02.24 | University of Guelph | 1736634 | 41634777 |
| HLFchuLabi1 | Chuanchia labiosa | Huanghe naked carp | | 279401 | Actinopterygii; Actinopte | GCA_058970085.1 | NCBI | ASM5897008v1 | Chromosome | 06.07.26 | Chinese academy of fishery | 27521252 | 37582881 |
| HLFcirMoli1 | Cirrhinus molitorella | Mud carp | Cirrhina molitorella | 172907 | Actinopterygii; Actinopte | GCA_033026305.1 | NCBI | C_molitorella v1.0 | Chromosome | 25.10.23 | Pearl River Fisheries Resea | 33095397 | 39863030 |
| HLFcirMrig1 | Cirrhinus mrigala | Mrigal carp | Cyprinus mrigala,C | 683832 | Actinopterygii; Actinopte | GCA_036247105.2 | NCBI | ASM3624710v2 | Chromosome | 24.06.24 | ICAR-Consortium Research | 3631979 | 37322513 |
| HLFcobHank1 | Cobitis hankugensis | Nakdong spined loach | | 287196 | Actinopterygii; Actinopte | GCA_062009627.1 | NCBI | ASM62009627v1 | Chromosome | 29.09.26 | Ewha Womans University | 1911142 | 46574858 |
| HLFcobTaen1 | Cobitis taenia | Spined loach | | 98395 | Actinopterygii; Actinopte | GCA_987197225.1 | NCBI | fCobTae1.hap1.1 | Chromosome | 08.09.26 | WELLCOME SANGER INST | 7494000 | 65888691 |
| HLFcolSair1 | Cololabis saira | Pacific saury | Scomberesox saira | 129043 | Actinopterygii; Actinopte | GCF_033807715.1 | NCBI | fColSai1.1 | Chromosome | 22.11.23 | National Insitute of Genetics | 8087617 | 47710000 |
| HLFconCong2 | Conger conger | European conger | Muraena conger | 82655 | Actinopterygii; Actinopte | GCF_963514075.1 | NCBI | fConCon1.1 | Chromosome | 29.09.23 | WELLCOME SANGER INST | 3090688 | 64882367 |
| HLFconMyri1 | Conger myriaster | Whitespotted conger | Astroconger myrias | 7943 | Actinopterygii; Actinopte | GCA_047653785.1 | NCBI | ASM4765378v1 | Chromosome | 11.02.25 | Yellow Sea Fisheries Resea | 16603000 | 58402862 |
| HLFcorGuic1 | Coreius guichenoti | Largemouth bronze gudgeon | Saurogobio guiche | 328532 | Actinopterygii; Actinopte | GCA_054643355.1 | NCBI | ASM5464335v1 | Chromosome | 22.01.26 | Southwest University | 42252924 | 42496135 |
| HLFcorHete1 | Coreius heterodon | Bronze gudgeon | Gobio heterodon | 171525 | Actinopterygii; Actinopte | GCA_054643365.1 | NCBI | ASM5464336v1 | Chromosome | 22.01.26 | Southwest University & Integ | 39138404 | 42603200 |
| HLFcorWhit1 | Coreoperca whiteheadi | Whiteheads eastern perch | | 228250 | Actinopterygii; Actinopte | GCA_011952105.1 | NCBI | corWhi6b | Chromosome | 09.04.20 | IGB Leibniz-Institute of Fres | 76587 | 28603870 |
| HLFcorInte1 | Corythoichthys intestinalis | Scribbled pipefish | Syngnatus intestina | 161448 | Actinopterygii; Actinopte | GCF_030265065.1 | NCBI | ASM3026506v1 | Chromosome | 20.06.23 | University of Idaho at Mosco | 56274649 | 59287289 |
| HLFcotGob1 | Cottus gobio | Bullhead | | 100952 | Actinopterygii; Actinopte | GCA_023566465.1 | NCBI | ASM2356646v1 | Chromosome | 31.05.22 | The Max Planck Institute of | 10505243 | 28016991 |
| HLFcroAlti1 | Cromileptes altivelis | Humpback grouper | Epinephelus altivel | 304459 | Actinopterygii; Actinopte | GCA_013133815.1 | NCBI | SYSU_Calt_1.1 | Chromosome | 21.05.20 | Sun Yat-sen University | 18269829 | 43466551 |
| HLFcteIdel1 | Ctenopharyngodon idella | Grass carp | Leuciscus idella,Cte | 7959 | Actinopterygii; Actinopte | GCF_019924925.1 | NCBI | HZGC01 | Chromosome | 14.09.21 | HuaZhong Agricultural Unive | 19319444 | 35662356 |
| HLFculAlbu1 | Culter alburnus | Topmouth culter | | 194366 | Actinopterygii; Actinopte | GCA_040182925.1 | NCBI | ASM4018292v1 | Chromosome | 17.06.24 | Freshwater Fisheries Resea | 32920630 | 43094527 |
| HLFcycLump1 | Cyclopterus lumpus | Lumpfish | lumpsucker | 8103 | Actinopterygii; Actinopte | GCF_009769545.1 | NCBI | fCycLum1.pri | Chromosome | 23.12.19 | Vertebrate Genomes Project | 4950682 | 23863342 |
| cynSem1 | Cynoglossus semilaevis | tongue sole | Cynoglossus (Arelia | 244447 | Actinopterygii; Actinopte | GCF_000523025.1 | NCBI | Cse_v1.0 | Chromosome | 28.01.14 | Beijing Genomics Institute | 27008 | 509861 |
| HLFcynNebu1A | Cynoscion nebulosus | Spotted seatrout | spotted weakfish,sp | 13029 | Actinopterygii; Actinopte | GCA_062014571.1 | NCBI | fCynNeb1.hap1 | Chromosome | 02.10.26 | Vertebrate Genomes Project | 25182514 | 28879128 |
| HLFcypLutr1 | Cyprinella lutrensis | Red shiner | Leuciscus lutrensis | 28791 | Actinopterygii; Actinopte | GCA_054825075.1 | NCBI | fCypLut1.hap1 | Chromosome | 29.01.26 | Vertebrate Genomes Project | 1164858 | 36156036 |
| HLFcypVenu1 | Cyprinella venusta | Blacktail shiner | | 28792 | Actinopterygii; Actinopte | GCA_038024135.1 | NCBI | fCypVen1.hap2 | Chromosome | 08.04.24 | Vertebrate Genomes Project | 1550857 | 35217774 |
| HLFcypDiab1 | Cyprinodon diabolis | Devils Hole pupfish | | 69136 | Actinopterygii; Actinopte | GCA_030533445.1 | NCBI | UCB_CyDiab_1.0 | Chromosome | 25.07.23 | UC Berkeley | 12045327 | 48018592 |
| HLFcypNeva1 | Cyprinodon nevadensis mione | Amargosa pupfish | | 69241 | Actinopterygii; Actinopte | GCA_030533455.1 | NCBI | UCB_CyNevMio_1.0 | Chromosome | 25.07.23 | UC Berkeley | 7641286 | 46318508 |
| cypVar1 | Cyprinodon variegatus | sheepshead minnow | | 28743 | Actinopterygii; Actinopte | GCF_000732505.1 | NCBI | C_variegatus-1.0 | Scaffold | 01.10.15 | Aquatic Genome Models | 20803 | 835301 |
| HLFcypCarp1 | Cyprinus carpio | Common carp | koi,fancy carp,carp | 7962 | Actinopterygii; Actinopte | GCF_018340385.1 | NCBI | ASM1834038v1 | Chromosome | 12.05.21 | Chinese Academy of Fishery | 1558716 | 29545497 |
| HLFdanAesc1 | Danio aesculapii | Panther danio | Danio sp. snakeski | 1142201 | Actinopterygii; Actinopte | GCF_903798145.1 | NCBI | fDanAes4.1 | Chromosome | 27.06.20 | SC | 1517104 | 55996547 |
| HLFdanKyat1 | Danio kyathit | Leopard danio | Danio kyathit stripe | 242068 | Actinopterygii; Actinopte | GCA_903798195.1 | NCBI | fDanKya3.1 | Chromosome | 27.06.20 | SC | 1264270 | 64228523 |
| HLFdanReri1 | Danio rerio | Zebrafish | zebra fish,Brachyda | 7955 | Actinopterygii; Actinopte | GCF_052040795.1 | NCBI | GRCz12ab | Complete Genome | 15.08.25 | National Human Genome Re | 59431669 | 59431669 |
| HLdanRerTub1 | Danio rerio | zebrafish | Danio frankei,leopa | 7955 | Actinopterygii; Actinopte | GCA_000767325.1 | NCBI | WGS31 | Scaffold | 24.05.10 | Wellcome Trust Sanger Insti | 24925 | 613723 |
| danRer10 | Danio rerio | zebrafish | Danio frankei,Brach | 7955 | Actinopterygii; Actinopte | GCF_000002035.5 | NCBI | GRCz10 | Chromosome | 02.09.14 | Genome Reference Consort | 1258148 | 2181225 |
| danRer11 | Danio rerio | zebrafish | zebra fish,Brachyda | 7955 | Actinopterygii; Actinopte | GCF_000002035.6 | NCBI | GRCz11 | Chromosome | 09.05.17 | Genome Reference Consort | 854399 | 4737936 |
| danRer7 | Danio rerio | zebrafish | Danio frankei,Brach | 7955 | Actinopterygii; Actinopte | GCF_000002035.4 | NCBI | Zv9 | Chromosome | 15.07.10 | Wellcome Trust Sanger Insti | 1073451 | 1551602 |
| HLFdasTrim1 | Dascyllus trimaculatus | Three spot damselfish | threespot dascyllus | 50790 | Actinopterygii; Actinopte | GCA_024666655.1 | NCBI | DTR_v1.0 | Chromosome | 16.08.22 | University of California Santa | 1014029 | 34909338 |
| HLFdatPolo1A | Datnioides polota | Four-banded tigerfish | Chaetodon quadrifa | 428446 | Actinopterygii; Actinopte | GCA_054851445.1 | NCBI | fDatPol1.hap1 | Chromosome | 30.01.26 | Vertebrate Genomes Project | 16295134 | 25086582 |
| HLFdecMaru1 | Decapterus maruadsi | Japanese scad | Caranx maruadsi | 58220 | Actinopterygii; Actinopte | GCA_030347415.2 | NCBI | ASM3034741v2 | Chromosome | 17.10.23 | Xiamen University | 13623203 | 32347610 |
| HLFdecDeco1 | Decorus decorus | Decorus carp | | 3363558 | Actinopterygii; Actinopte | GCA_054729235.1 | NCBI | ASM5472923v1 | Chromosome | 26.01.26 | Pearl River Fisheries Resea | 41110183 | 42948092 |
| dicLab1 | Dicentrarchus labrax | European seabass | Sciaena labrax,Eur | 13489 | Actinopterygii; Actinopte | GCA_000689215.1 | NCBI | seabass_V1.0 | Scaffold | 09.04.14 | MPI-PZ | 54134 | 26439989 |

### Supplementary Table 10: Fish genomes aligned to the medaka T2T assembly.

The reference species is in bold.

| Assembly name | Species | Common name | Other species names | Species Taxonomy ID | Taxonomic Lineage | NCBI accession | Source of assembly | NCBI assembly name | NCBI assembly status | Submission date | Submitter organization | contig N50 (bp) | scaffold N50 (bp) |
|---|---|---|---|---|---|---|---|---|---|---|---|---|---|
| HLFdipBima1A | Diplecogaster bimaculata | Two-spotted clingfish | Cyclopterus bimacu | 210029 | Actinopterygii; Actinopte | GCA_976919225.1 | NCBI | fDipBim1.hap1.1 | Chromosome | 26.10.25 | WELLCOME SANGER INST | 945583 | 90355791 |
| HLFdipMacu1 | Diptychus maculatus | Scaly osman | | 263537 | Actinopterygii; Actinopte | GCA_059056285.1 | NCBI | ASM5905628v1 | Chromosome | 07.07.26 | Hubei Normal University | 2837525 | 34253935 |
| HLFdisEleg1 | Dissostichus eleginoides | Patagonian toothfish | Chilean sea bass | 100907 | Actinopterygii; Actinopte | GCA_031216635.1 | NCBI | KU_De_1.0 | Chromosome | 08.09.23 | Korea University | 4228958 | 36024567 |
| HLFdisMacr1 | Distoechodon macrophthalmus | Redwing fish | | 3128908 | Actinopterygii; Actinopte | GCA_046865685.1 | NCBI | ASM4686568v1 | Chromosome | 22.01.25 | Yangtze River Fisheries Res | 35622143 | 37680446 |
| HLFdorExci1 | Doryrhamphus excisus | Bluestripe pipefish | | 161450 | Actinopterygii; Actinopte | GCF_030265055.1 | NCBI | RoL_Dexc_1.0 | Chromosome | 30.06.23 | University of Idaho at Mosco | 18835985 | 21699758 |
| HLFdunDact1 | Dunckerocampus dactyliophor | Ringed pipefish | Syngnathus dactyli | 161453 | Actinopterygii; Actinopte | GCF_027744805.1 | NCBI | RoL_Ddac_1.1 | Chromosome | 13.01.23 | University of Idaho at Mosco | 26519775 | 32514960 |
| HLFechNauc1 | Echeneis naucrates | Live sharksucker | | 173247 | Actinopterygii; Actinopte | GCA_900963305.2 | NCBI | fEcheNa1.2 | Chromosome | 24.04.21 | Wellcome Sanger Institute | 12371513 | 23287306 |
| HLFechVipe1 | Echiichthys vipera | Lesser weever | Trachinus vipera | 94984 | Actinopterygii; Actinopte | GCA_963691815.1 | NCBI | fEchVip8.1 | Chromosome | 07.12.23 | WELLCOME SANGER INST | 2579157 | 33039917 |
| HLFeleAnt2 | Electrona antarctica | Antarctic lanternfish | Scopelus antarcticu | 206093 | Actinopterygii; Actinopte | GCA_951216825.1 | WELLCOME SANGER INSTITUTE | | | 27.03.25 | | 1002537 | 53633514 |
| HLFeleMacl1 | Eleginops maclovinus | Patagonian blennie | Eleginus maclovinu | 56733 | Actinopterygii; Actinopte | GCF_036324505.1 | NCBI | JC_Emac_rtc_rv5 | Chromosome | 01.02.24 | catchenlab_notothenioids | 7582354 | 26674500 |
| HLFeleTetr1 | Eleutheronema tetradactylum | Indian salmon | blue threadfin,blue | 210139 | Actinopterygii; Actinopte | GCA_046255195.1 | NCBI | ASM4625519v1 | Chromosome | 23.12.24 | GuangDong Ocean Universi | 21329324 | 23892743 |
| HLFeloBamb1 | Elopichthys bambusa | Yellowcheek | Leuciscus bambusa | 238031 | Actinopterygii; Actinopte | GCA_037101425.1 | NCBI | HZAU_Ebam_v1 | Chromosome | 19.03.24 | Huazhong agricultural unive | 9879208 | 33649237 |
| HLFenoArma1A | Enoplosus armatus | Old wife | Chaetodon armatus | 215367 | Actinopterygii; Actinopte | GCF_043641665.1 | NCBI | fEnoArm2.hap1 | Chromosome | 30.10.24 | Ocean Genomes | 17101116 | 25576037 |
| HLFentAequ1 | Entelurus aequoreus | Snake pipefish | Syngnathus aequo | 161455 | Actinopterygii; Actinopte | GCF_033978785.1 | NCBI | RoL_Eaeq_v1.1 | Chromosome | 01.12.23 | University of Idaho at Mosco | 2039131 | 75786231 |
| HLFepiAwoa1 | Epinephelus awoara | Yellow grouper | Serranus awoara | 152218 | Actinopterygii; Actinopte | GCA_035609425.1 | NCBI | E.awoara.final_Chr_v1 | Chromosome | 12.01.24 | Sun Yat-sen University | 39766707 | 41385296 |
| HLFepiBrun1 | Epinephelus bruneus | Longtooth grouper | | 323802 | Actinopterygii; Actinopte | GCA_041684075.1 | NCBI | ASM4168407v1 | Chromosome | 03.09.24 | Southern Marine Science an | 37846384 | 44327078 |
| HLFepiCyan1 | Epinephelus cyanopodus | Specked blue grouper | Serranus cyanopod | 308565 | Actinopterygii; Actinopte | GCA_026686955.1 | NCBI | XMU_epcya_1.0 | Chromosome | 06.12.22 | Xiamen University | 5850290 | 41979993 |
| HLFepiFusc1 | Epinephelus fuscoguttatus | Brown-marbled grouper | Perca summana fu | 293821 | Actinopterygii; Actinopte | GCF_011397635.1 | NCBI | E.fuscoguttatus.final_Chr_v1 | Chromosome | 20.02.20 | Epinephelus fuscoguttatus | 13857438 | 44419306 |
| HLFepiLanc1 | Epinephelus lanceolatus | Giant grouper | Promicrops lanceol | 310571 | Actinopterygii; Actinopte | GCF_005281545.1 | NCBI | ASM528154v1 | Chromosome | 13.05.19 | Yellow Sea Fisheries Resea | 159800 | 46227939 |
| HLFepiPoly1 | Epinephelus polyphekadion | Camoflage grouper | Serranus polypheka | 241181 | Actinopterygii; Actinopte | GCA_041411175.1 | NCBI | OUC_Epol_1.0 | Chromosome | 23.08.24 | Sanya Oceanographic Institu | 40804240 | 47393752 |
| HLFepiTuku1 | Epinephelus tukula | Potato grouper | | 327770 | Actinopterygii; Actinopte | GCA_021130775.1 | NCBI | ASM2113077v1 | Chromosome | 09.12.21 | Yellow Sea Fisheries Resea | 5367377 | 44727000 |
| HLesoLuc1 | Esox lucius | northern pike | | 8010 | Actinopterygii; Actinopte | GCF_004634155.1 | NCBI | Eluc_v4 | Chromosome | 17.04.19 | University of Victoria | 3396779 | 37550661 |
| esoLuc1 | Esox lucius | northern pike | | 8010 | Actinopterygii; Actinopte | GCF_000721915.1 | NCBI | EsoLuc1.0 | Chromosome | 09.07.14 | University of Victoria | 16909 | 700535 |
| HLFethCrag1 | Etheostoma cragini | Arkansas darter | | 417921 | Actinopterygii; Actinopte | GCF_013103735.1 | NCBI | CSU_Ecrag_1.0 | Chromosome | 15.05.20 | Kellogg Biological Station, M | 45088 | 27593271 |
| HLFethNigr1 | Etheostoma nigrum | Johnny darter | | 54337 | Actinopterygii; Actinopte | GCA_029931835.1 | NCBI | UBuf_Engr_1.0 | Chromosome | 15.05.23 | University at Buffalo | 825597 | 30196034 |
| HLFethPer1 | Etheostoma perlongum | Waccamaw darter | Boleosoma perlong | 655342 | Actinopterygii; Actinopte | GCA_026937815.1 | NCBI | UBuf_Eper_1.0 | Chromosome | 16.12.22 | University at Buffalo | 2285889 | 30810032 |
| HLethSpe1 | Etheostoma spectabile | orangethroat darter | Poecilichthys spect | 54343 | Actinopterygii; Actinopte | GCA_008692095.1 | NCBI | UIUC_Espe_1.0 | Chromosome | 07.10.19 | University of Illinois at Urban | 26023 | 30497795 |
| HLFeutAffi1 | Euthynnus affinis | Eastern little tuna | island bonito,island | 8227 | Actinopterygii; Actinopte | GCA_029490765.1 | NCBI | ASM2949076v1 | Chromosome | 06.04.23 | Chinese Academy of Fishery | 11935974 | 33806689 |
| HLFeutGurn1 | Eutrigla gurnardus | Grey gurnard | Trigla gurnardus,Ch | 426098 | Actinopterygii; Actinopte | GCA_963514095.1 | NCBI | fEutGur1.1 | Chromosome | 29.09.23 | WELLCOME SANGER INST | 2351664 | 29198404 |
| HLFfisComm1 | Fistularia commersonii | Bluespotted cornetfish | | 215343 | Actinopterygii; Actinopte | GCA_046529025.1 | NCBI | IHB_Fcom_v1 | Chromosome | 07.01.25 | University of Chinese Acade | 15678885 | 18690012 |
| HLFfunDiap1A | Fundulus diaphanus | Banded killifish | Hydrargira diaphan | 54267 | Actinopterygii; Actinopte | GCA_037039145.1 | NCBI | fFunDia1.hap1 | Chromosome | 06.03.24 | Vertebrate Genomes Project | 11036555 | 57717734 |
| HLFfunHete1 | Fundulus heteroclitus | Mummichog | Cobitis heteroclita,k | 8078 | Actinopterygii; Actinopte | GCF_011125445.2 | NCBI | MU-UCD_Fhet_4.1 | Chromosome | 13.08.20 | University of Missouri | 587965 | 39340135 |
| gadMor1 | Gadus morhua | Atlantic cod | | 8049 | Actinopterygii; Actinopte | GCA_000231765.1 | NCBI | GadMor_May2010 | Scaffold | 26.08.11 | Genofisk | 2311 | 393166 |
| HLFgamAffi1 | Gambusia affinis | Western mosquitofish | Heterandria affinis | 33528 | Actinopterygii; Actinopte | GCF_019740435.1 | NCBI | SWU_Gaff_1.0 | Chromosome | 25.08.21 | Southwest University | 12906370 | 29761488 |
| HLFgamHolb1A | Gambusia holbrooki | Eastern mosquitofish | Gambusia affinis ho | 37273 | Actinopterygii; Actinopte | GCA_965282415.1 | NCBI | fGamHol4.hap1.1 | Chromosome | 18.05.25 | WELLCOME SANGER INST | 15918108 | 29628722 |
| HLFgarRufa1 | Garra rufa | Red garra | Discognathus rufus | 137080 | Actinopterygii; Actinopte | GCF_049309525.1 | NCBI | GarRuf1.0 | Chromosome | 05.04.25 | University of Vienna | 132089 | 49275370 |
| HLFgarYaji1 | Garra yajiangensis | Yajiang garra | Garra sp. GT ZG-2 | 2339277 | Actinopterygii; Actinopte | GCA_060260735.1 | NCBI | ZJOU_Gaya_1.0 | Chromosome | 19.08.26 | Zhejiang Ocean University | 39560000 | 40352070 |
| HLFgasAcul3A | Gasterosteus aculeatus | Three-spined stickleback | three spined stickle | 69293 | Actinopterygii; Actinopte | GCF_964276395.1 | NCBI | fGasAcu3.hap1.1 | Chromosome | 28.10.24 | WELLCOME SANGER INST | 2544530 | 21933526 |
| gasAcu1 | Gasterosteus aculeatus | three-spined stickleback | three spined stickle | 69293 | Actinopterygii; Actinopte | GCA_000180675.1 | NCBI | ASM18067v1 | Contig | 01.02.06 | - | 83204 | 83204 |
| HLgasAcu2 | Gasterosteus aculeatus aculea | three-spined stickleback | | 481459 | Actinopterygii; Actinopte | GCF_016920845.1 | NCBI | GAculeatus_UGA_version5 | Chromosome | 23.02.21 | University of Georgia | 485752 | 20445003 |
| HLFgirMult1 | Girardinichthys multiradiatus | Dark-edged Splitfin | Characodon multira | 208333 | Actinopterygii; Actinopte | GCF_021462225.1 | NCBI | DD_fGirMul_XY1 | Chromosome | 24.02.22 | Max Planck Institute of Mole | 13818222 | 47419401 |
| HLFgobGobi1 | Gobio gobio | Gudgeon | Cyprinus gobio | 27704 | Actinopterygii; Actinopte | GCF_949357685.1 | NCBI | fGobGob1.1 | Chromosome | 10.03.23 | WELLCOME SANGER INST | 2576923 | 58069932 |
| HLFgobRaru1 | Gobiocypris rarus | Rare gudgeon | | 143606 | Actinopterygii; Actinopte | GCA_023029165.1 | NCBI | ASM2302916v1 | Chromosome | 18.04.22 | Center for Ecological and En | 11968494 | 42384560 |
| HLFgobNig1 | Gobius niger | Black goby | | 85417 | Actinopterygii; Actinopte | GCA_951799975.1 | NCBI | fGobNig1.1 | Chromosome | 27.05.23 | WELLCOME SANGER INST | 3365000 | 36708673 |
| HLFgobPaga1A | Gobius paganellus | Rock goby | | 85418 | Actinopterygii; Actinopte | GCA_987197155.1 | NCBI | fGobPag2.hap1.1 | Chromosome | 08.09.26 | WELLCOME SANGER INST | 32864919 | 34791490 |
| HLFgouWild1 | Gouania willdenowi | Blunt-snouted clingfish | Lepadogaster willde | 441366 | Actinopterygii; Actinopte | GCA_900634775.2 | NCBI | fGouWil2.2 | Chromosome | 31.07.20 | SC | 1838341 | 38978045 |
| HLFgymCern1 | Gymnocephalus cernua | Ruffe | Perca cernua,Gym | 57865 | Actinopterygii; Actinopte | GCA_023631565.1 | NCBI | fGymCer.pri | Chromosome | 02.06.22 | The Max Planck Institute of | 10943015 | 38241521 |
| HLFgymEckl1 | Gymnocypris eckloni scoliostor | Yellow River scaleless carp | Gymnocypris scolio | 334712 | Actinopterygii; Actinopte | GCA_027564155.1 | NCBI | ASM2756415v1 | Chromosome | 09.01.23 | Institute of Hydrobiology, Ch | 2001950 | 37113662 |
| HLFgymPach1 | Gymnodiptychus pachycheilus | Thicklipped naked carp | | 263534 | Actinopterygii; Actinopte | GCA_054643165.1 | NCBI | ASM5464316v1 | Chromosome | 22.01.26 | Sichuan University | 5588585 | 70769773 |
| HLFgymBra2 | Gymnoscopelus braueri | Brauers lanternfish | Myctophum brauer | 948025 | Actinopterygii; Actinopte | GCA_963280865.1 | WELLCOME SANGER INSTITUTE | | | 27.03.25 | | 901999 | 55139090 |
| HLFgymMic1 | Gymnoscopelus microlampas | minispotted lanternfish | | 1090481 | Actinopterygii; Actinopte | GCA_963454915.1 | WELLCOME SANGER INSTITUTE | | | 27.03.25 | | 1741000 | 55298648 |
| HLFgymJava1 | Gymnothorax javanicus | Giant moray | Lycodontis javanicu | 473457 | Actinopterygii; Actinopte | GCA_029692085.1 | NCBI | GJAV_1.0 | Chromosome | 12.04.23 | GenoFish | 24488841 | 133528002 |
| HLFgmyMori1 | Gymnothorax moringa | Spotted moray | Muraena moringa | 182438 | Actinopterygii; Actinopte | GCA_978019835.1 | NCBI | fGymMor1.1 | Chromosome | 01.02.26 | Genoscope | 51686000 | 94562300 |
| HLFgymRee1 | Gymnothorax reevesii | Reeves moray | Muraena reevesii,G | 473459 | Actinopterygii; Actinopte | GCA_029721435.1 | NCBI | ASM2972143v1 | Chromosome | 18.04.23 | Zhongkai University of Agric | 53379876 | 112885341 |
| HLFgyrAymo1 | Gyrinocheilus aymonieri | Siamese algae eater | Psilorhynchus aym | 154816 | Actinopterygii; Actinopte | GCA_051167395.1 | NCBI | ASM5116739v1 | Chromosome | 01.07.25 | Institute of Hydrobiology, Ch | 11731257 | 18993287 |
| HLFhapBurt2A | Haplochromis burtoni | Burtons mouthbrooder | Chromis burtoni,As | 8153 | Actinopterygii; Actinopte | GCA_054883305.1 | NCBI | fHapBur2.hap1 | Chromosome | 30.01.26 | Vertebrate Genomes Project | 9972013 | 41410517 |
| hapBur1 | Haplochromis burtoni | Burtons mouthbreeder | Astatotilapia burton | 8153 | Actinopterygii; Actinopte | GCF_000239415.1 | NCBI | AstBur1.0 | Scaffold | 22.12.11 | Broad Institute | 21886 | 1194190 |
| HLFharAnta2A | Harpagifer antarcticus | Antarctic spiny plunderfish | Harpagifer bispinis | 43256 | Actinopterygii; Actinopte | GCA_985557965.1 | NCBI | fHarAnt1.hap1.2 | Chromosome | 04.07.26 | Wellcome Sanger Institute | 17034000 | 46795402 |
| HLFhemLabe1 | Hemibarbus labeo | Barbel steed | Hemibarbus schleg | 328524 | Actinopterygii; Actinopte | GCA_056632655.1 | NCBI | ASM5663265v1 | Complete Genome | 08.04.26 | Zhejiang Fisheries Technica | 41151637 | 41151637 |

### Supplementary Table 10: Fish genomes aligned to the medaka T2T assembly.

The reference species is in bold.

| Assembly name | Species | Common name | Other species names | Species Taxonomy ID | Taxonomic Lineage | NCBI accession | Source of assembly | NCBI assembly name | NCBI assembly status | Submission date | Submitter organization | contig N50 (bp) | scaffold N50 (bp) |
|---|---|---|---|---|---|---|---|---|---|---|---|---|---|
| HLFhemMacu1 | Hemibarbus maculatus | Spotted steed | | 291814 | Actinopterygii; Actinopte | GCA_052109935.1 | NCBI | ASM5210993v1 | Chromosome | 18.08.25 | Zhejiang Institute of Freshwa | 32679160 | 43840272 |
| HLFhexOtak1 | Hexagrammos otakii | Fat greenling | Hexagrammos lago | 72450 | Actinopterygii; Actinopte | GCA_043790635.1 | NCBI | ASM4379063v1 | Chromosome | 25.10.24 | Marine Science Research in | 2391995 | 27834403 |
| HLFhipAbdo1 | Hippocampus abdominalis | Big-belly seahorse | | 109274 | Actinopterygii; Actinopte | GCA_018466805.1 | NCBI | ZJU1.0 | Chromosome | 25.05.21 | Zhejiang University | 8410403 | 21766359 |
| HLFhipTrim1 | Hippocampus trimaculatus | Longnose seahorse | | 109291 | Actinopterygii; Actinopte | GCA_043880055.1 | NCBI | ASM4388005v1 | Chromosome | 28.10.24 | BGI | 18815405 | 23853725 |
| HLFhipZost1 | Hippocampus zosterae | Dwarf seahorse | | 109293 | Actinopterygii; Actinopte | GCF_025434085.1 | NCBI | ASM2543408v3 | Chromosome | 29.09.22 | University of Idaho at Mosco | 22513697 | 26043804 |
| HLFhipHipp1 | Hippoglossus hippoglossus | Atlantic halibut | Pleuronectes hippo | 8267 | Actinopterygii; Actinopte | GCF_009819705.1 | NCBI | fHipHip1.pri | Chromosome | 31.12.19 | Vertebrate Genomes Project | 7020318 | 26312018 |
| HLFhipSten1 | Hippoglossus stenolepis | Pacific halibut | | 195615 | Actinopterygii; Actinopte | GCF_022539355.2 | NCBI | HSTE1.2 | Chromosome | 10.03.22 | International Pacific Halibut | 4638087 | 27288303 |
| HLFhomVari1 | Homatula variegata | Variegated brook loach | Paracobitis variega | 297507 | Actinopterygii; Actinopte | GCA_052674685.1 | NCBI | ASM5267468v1 | Chromosome | 16.09.25 | Leshan Vocational & Technic | 24051685 | 24138896 |
| HLFhomWuli1 | Homatula wuliangensis | Homatula wuliangensis | Paracobitis sp. 1 R | 759875 | Actinopterygii; Actinopte | GCA_062052855.1 | NCBI | HUNAU_Hwul_1.0 | Chromosome | 21.10.26 | Hunan Agricultural University | 10233600 | 25421402 |
| HLFhypImm1 | Hyperoplus immaculatus | Greater sand-eel | Ammodytes immac | 1484357 | Actinopterygii; Actinopte | GCA_949357725.1 | NCBI | fHypImm3.1 | Chromosome | 08.04.23 | WELLCOME SANGER INST | 1486508 | 31412174 |
| HLFhypLanc1 | Hyperoplus lanceolatus | Great sand-eel | Ammodytes lanceo | 508657 | Actinopterygii; Actinopte | GCA_026929865.2 | NCBI | TBG_H_lanceolatus_asm_v | Chromosome | 31.01.23 | Senckenberg Nature Resear | 31308663 | 33676134 |
| HLFhypMoli1 | Hypophthalmichthys molitrix | Silver carp | Leuciscus molitrix | 13095 | Actinopterygii; Actinopte | GCA_037950675.1 | NCBI | Hypophthalmichthys_molitrix | Chromosome | 04.04.24 | Institute of Hydrobiology, Ch | 28747666 | 33452159 |
| HLFhypNobi1 | Hypophthalmichthys nobilis | Bighead carp | Aristichthys nobilis, | 7965 | Actinopterygii; Actinopte | GCA_037950665.1 | NCBI | Hypophthalmichthys_nobilis_ | Chromosome | 04.04.24 | Institute of Hydrobiology, Ch | 31487454 | 34471165 |
| HLFhypVern1 | Hypsibarbus vernayi | Vernays barb | Barbus vernayi,Pur | 357531 | Actinopterygii; Actinopte | GCA_041146585.1 | NCBI | ASM4114658v1 | Chromosome | 12.08.24 | Perl River Fisheries Researc | 24664838 | 28194262 |
| HLFilySpec1 | Ilyophis sp. 1 JC-2022 | Cutthroat eel sp1 | | 2920201 | Actinopterygii; Actinopte | GCA_022702515.1 | NCBI | ASM2270251v1 | Chromosome | 28.03.22 | Chinese Academy of Scienc | 3455548 | 121130272 |
| HLFilySpec3 | Ilyophis sp. 2 JC-2022 | Cutthroat eel spec specimen 3 | | 2920202 | Actinopterygii; Actinopte | GCA_022702525.1 | NCBI | ASM2270252v1 | Chromosome | 28.03.22 | Chinese Academy of Scienc | 2769000 | 115311279 |
| HLFistPlat1 | Istiophorus platypterus | Indo-Pacific sailfish | Xiphias platypterus | 13575 | Actinopterygii; Actinopte | GCA_016859345.1 | NCBI | ASM1685934v1 | Chromosome | 12.02.21 | Institute of Deep-Sea Scienc | 11851605 | 26283175 |
| HLFjinAbbr1 | Jinshaia abbreviata | Jinshai river loach | Homaloptera abbre | 278181 | Actinopterygii; Actinopte | GCA_062029495.1 | NCBI | Jab_genome.fasta | Chromosome | 10.10.26 | Institute of Hydrobiology, Ch | 14065307 | 21772025 |
| HLFkatPel1 | Katsuwonus pelamis | Skipjack tuna | Euthynnus pelamis | 8226 | Actinopterygii; Actinopte | GCA_041053085.1 | NCBI | ASM4105308v1 | Chromosome | 05.08.24 | Sun Yat-sen University | 11187421 | 32733951 |
| HLFkauNuch1 | Kaupichthys nuchalis | Collared eel | | 182426 | Actinopterygii; Actinopte | GCA_978019975.1 | NCBI | fKauNuc1.1 | Chromosome | 29.01.26 | Genoscope | 77495999 | 123633232 |
| HLFkniCauc1 | Knipowitschia caucasica | Caucasian dwarf goby | Pomatoschistus ca | 637954 | Actinopterygii; Actinopte | GCA_964034765.1 | NCBI | kcau_genome_v1 | Chromosome | 04.05.24 | university of cologne, biocen | 1165360 | 43016011 |
| HLFkryMarm1 | Kryptolebias marmoratus | Mangrove rivulus | matanzas rivulus,R | 37003 | Actinopterygii; Actinopte | GCF_001649575.2 | NCBI | ASM164957v2 | Chromosome | 16.11.20 | Washington State University | 57646 | 28170849 |
| HLFlabRohi1 | Labeo rohita | Rohu | Cyprinus rohita,Jay | 84645 | Actinopterygii; Actinopte | GCF_022985175.1 | NCBI | IGBB_LRoh.1.0 | Chromosome | 19.04.22 | Mississippi State University | 1265157 | 37901974 |
| HLFlabTrew1 | Labeotropheus trewavasae | Scrapermouth mbuna | | 120210 | Actinopterygii; Actinopte | GCA_047663975.1 | NCBI | ASM4766397v1 | Chromosome | 12.02.25 | University of Maryland | 37729116 | 39702102 |
| HLFlabDimi1 | Labroides dimidiatus | Bluestreak cleaner wrasse | Cossyphus dimidia | 241309 | Actinopterygii; Actinopte | GCA_030710495.1 | NCBI | ASM3071049v1 | Chromosome | 21.08.23 | The University of Hong Kong | 9709478 | 33588937 |
| HLFlabBerg1 | Labrus bergylta | Ballan wrasse | | 56723 | Actinopterygii; Actinopte | GCF_963930695.1 | NCBI | fLabBer1.1 | Chromosome | 31.01.24 | WELLCOME SANGER INST | 2715806 | 31261685 |
| HLFlabMixt1 | Labrus mixtus | Cuckoo wrasse | | 508554 | Actinopterygii; Actinopte | GCF_963584025.1 | NCBI | fLabMix1.1 | Chromosome | 05.11.23 | WELLCOME SANGER INST | 2678957 | 30403003 |
| HLFlatMacu1 | Lateolabrax maculatus | Spotted sea bass | Labrax maculatus,H | 315492 | Actinopterygii; Actinopte | GCA_031216445.1 | NCBI | YSFRI_Lmacu_1.1 | Chromosome | 07.09.23 | Yellow Sea Fisheries Resea | 27954791 | 27954791 |
| HLFlatCalc1 | Lates calcarifer | Barramundi perch | barramundi,Asian s | 8187 | Actinopterygii; Actinopte | GCF_001640805.2 | NCBI | TLL_Latcal_v3 | Chromosome | 01.08.22 | Temasek Life Sciences Labo | 1379868 | 25538952 |
| lepOcu1 | Lepisosteus oculatus | spotted gar | | 7918 | Actinopterygii; Actinopte | GCF_000242695.1 | NCBI | LepOcu1 | Chromosome | 13.01.12 | Broad Institute | 68337 | 6928108 |
| HLFlepElon1 | Leptobotia elongata | Royal clown loach | imperial flower loac | 143403 | Actinopterygii; Actinopte | GCA_039881065.1 | NCBI | Leptobotia_elongata_female | Chromosome | 29.05.24 | marine | 18908109 | 22850000 |
| HLFlepSava1 | Lepturacanthus savala | Savalani hairtail | Trichiurus savala | 435161 | Actinopterygii; Actinopte | GCA_030544235.1 | NCBI | ASM3054423v1 | Chromosome | 08.08.23 | Guangdong Ocean Universit | 19013249 | 32774443 |
| HLFlepFimb1 | Lepturichthys fimbriata | Thintail hillstream loach | Homaloptera fimbri | 241444 | Actinopterygii; Actinopte | GCA_051168995.1 | NCBI | ASM5116899v1 | Chromosome | 01.07.25 | Institute of Hydrobiology, Ch | 16320677 | 20904794 |
| HLFleuDeli1 | Leucaspius delineatus | Sunbleak | Squalius delineatus | 58323 | Actinopterygii; Actinopte | GCA_023718395.1 | NCBI | ASM2371839v1 | Chromosome | 22.06.22 | The Max Planck Institute of | 6550053 | 47578067 |
| HLFleuIdus1 | Leuciscus idus | Ide | orfe,Cyprinus idus,s | 69811 | Actinopterygii; Actinopte | GCA_021554675.1 | NCBI | fLeuIdu1.pri.20210917 | Chromosome | 23.01.22 | The Max Planck Institute of | 6028738 | 42071081 |
| HLFleuLeuc1 | Leuciscus leuciscus | Common dace | graining,dace,Cypr | 58325 | Actinopterygii; Actinopte | GCF_965113295.1 | NCBI | fLeuLeu2.hap1.1 | Chromosome | 24.01.25 | WELLCOME SANGER INST | 1661817 | 43730789 |
| HLFleuWale1 | Leuciscus waleckii | Amur ide | Leuciscus tumensis | 155063 | Actinopterygii; Actinopte | GCA_059995465.1 | NCBI | ASM5999546v1 | Chromosome | 11.08.26 | Inner Mongolia Agricultural U | 43431996 | 43431996 |
| HLFlimLima1 | Limanda limanda | Common dab | Liopsetta limanda,c | 27771 | Actinopterygii; Actinopte | GCF_963576545.1 | NCBI | fLimLim1.1 | Chromosome | 03.11.23 | WELLCOME SANGER INST | 3420448 | 28632645 |
| HLFlipTana1 | Liparis tanakae | Tanakas snailfish | Liparis tanakai,Cyc | 230148 | Actinopterygii; Actinopte | GCA_036178185.1 | NCBI | Tanakav1 | Chromosome | 31.01.24 | Northwestern Polytechnical | 5908986 | 23043945 |
| HLFlipPhol1 | Lipophrys pholis | Shanny | Blennius pholis | 56720 | Actinopterygii; Actinopte | GCA_963383615.1 | NCBI | fLipPho2.1 | Chromosome | 26.08.23 | WELLCOME SANGER INST | 3299550 | 31905247 |
| HLFlutEry1 | Lutjanus erythropterus | Crimson snapper | | 211835 | Actinopterygii; Actinopte | GCA_020091685.1 | NCBI | ASM2009168v1 | Chromosome | 23.09.21 | Guangdong Ocean Universit | 2781023 | 40645435 |
| HLFlycPaci1A | Lycodopsis pacificus | Blackbelly eelpout | Lycodes pacificus | 1772091 | Actinopterygii; Actinopte | GCA_028021495.1 | NCBI | fLycPai1.hap1 | Scaffold | 26.01.23 | Vertebrate Genomes Project | 4650094 | 28110170 |
| HLFmacOper1 | Macropodus opercularis | Paradise fish | Labrus opercularis | 158451 | Actinopterygii; Actinopte | GCA_030770545.1 | NCBI | macOpe2 | Chromosome | 21.08.23 | National Human Genome Re | 19217602 | 19217602 |
| HLFmasArma1 | Mastacembelus armatus | Zig-zag eel | Macrognathus arma | 205130 | Actinopterygii; Actinopte | GCA_900324485.3 | NCBI | fMasArm1.3 | Chromosome | 24.04.21 | Wellcome Sanger Institute | 8014513 | 25090313 |
| HLFmasLong1 | Masticbarbus longipinnis | Longfin barb | Acrossocheilus ste | 1776112 | Actinopterygii; Actinopte | GCA_984577685.1 | NCBI | AL_hap1 | Chromosome | 29.05.26 | Institute of Hydrobiology, Ch | 33493907 | 36448031 |
| mayZeb1 | Maylandia zebra | zebra mbuna | Metriaclima zebra,P | 106582 | Actinopterygii; Actinopte | GCF_000238955.1 | NCBI | MetZeb1.1 | Scaffold | 11.07.12 | Broad Institute | 19949 | 3702874 |
| HLFmedFulg1 | Meda fulgida | Spikedace | | 67549 | Actinopterygii; Actinopte | GCA_030578275.1 | NCBI | ASM3057827v1 | Chromosome | 08.08.23 | UC Berkeley | 21275988 | 34805954 |
| HLFmegAmbl1 | Megalobrama amblycephala | Wuchang bream | Chinese blunt snou | 75352 | Actinopterygii; Actinopte | GCF_018812025.1 | NCBI | ASM1881202v1 | Chromosome | 09.06.21 | Huazhong Agricultural Unive | 2576066 | 42265598 |
| HLFmegAtla1 | Megalops atlanticus | Tarpon | Megalops sp. BCF- | 7932 | Actinopterygii; Actinopte | GCA_051993145.1 | NCBI | ASM5199314v1 | Scaffold | 13.08.25 | Fish10K | 78757 | 7235817 |
| HLmegCyp1 | Megalops cyprinoides | Indo-Pacific tarpon | Clupea cyprinoides | 118141 | Actinopterygii; Actinopte | GCF_013368585.1 | NCBI | fMegCyp1.pri | Chromosome | 23.06.20 | Vertebrate Genomes Project | 26850664 | 38251172 |
| HLFmelGela1 | Melanostigma gelatinosum | Limp eelpout | | 1091424 | Actinopterygii; Actinopte | GCA_949748355.1 | NCBI | fMelGel1.1 | Chromosome | 08.04.23 | WELLCOME SANGER INST | 1934223 | 27978033 |
| HLFmelBoes1 | Melanotaenia boesemani | Boesemans rainbowfish | | 1250792 | Actinopterygii; Actinopte | GCF_017639745.1 | NCBI | fMelBoe1.pri | Chromosome | 30.03.21 | Vertebrate Genomes Project | 9299978 | 37878235 |
| HLFmelDubo1 | Melanotaenia duboulayi | Duboulays rainbowfish | Atherinichthys dubo | 120843 | Actinopterygii; Actinopte | GCA_026261665.1 | NCBI | ASM2626166v1 | Chromosome | 23.11.22 | Flinders University | 11943 | 36196323 |
| HLFmicVari1 | Microchirus variegatus | Thickback sole | Pleuronectes varieg | 90074 | Actinopterygii; Actinopte | GCA_963457635.1 | NCBI | fMicVar1.1 | Chromosome | 20.09.23 | WELLCOME SANGER INST | 2444644 | 29835075 |
| HLFmicDolo1 | Micropterus dolomieu | Smallmouth bass | Micropterus velox,s | 147949 | Actinopterygii; Actinopte | GCF_021292245.1 | NCBI | ASM2129224v1 | Chromosome | 11.01.22 | Cornell University | 46775 | 34173225 |
| HLFmicKitt1 | Microstomus kitt | Lemon sole | Pleuronectes kitt | 106175 | Actinopterygii; Actinopte | GCA_964266715.1 | NCBI | fMicKit1.1 | Chromosome | 26.09.24 | WELLCOME SANGER INST | 2288625 | 25769083 |
| HLFmisAngu1 | Misgurnus anguillicaudatus | Pond loach | weather loach,gold | 75329 | Actinopterygii; Actinopte | GCF_027580225.2 | NCBI | ASM2758022v2 | Chromosome | 13.11.24 | Huazhong Agriculture Unive | 41472457 | 41472457 |
| HLFmugCeph1 | Mugil cephalus | Flathead mullet | Mugil japonicus,Mu | 48193 | Actinopterygii; Actinopte | GCF_022458985.1 | NCBI | CIBA_Mcephalus_1.1 | Chromosome | 04.03.22 | ICAR - Central Institute of Br | 20153794 | 28326520 |
| HLFmugChul1 | Mugilogobius chulae | Yellowstripe goby | Vaimosa chulae | 88201 | Actinopterygii; Actinopte | GCA_046056395.1 | NCBI | ASM4605639v1 | Chromosome | 17.12.24 | Guangdong Laboratory Anim | 701221 | 42457289 |

### Supplementary Table 10: Fish genomes aligned to the medaka T2T assembly.

The reference species is in bold.

| Assembly name | Species | Common name | Other species names | Species Taxonomy ID | Taxonomic Lineage | NCBI accession | Source of assembly | NCBI assembly name | NCBI assembly status | Submission date | Submitter organization | contig N50 (bp) | scaffold N50 (bp) |
|---|---|---|---|---|---|---|---|---|---|---|---|---|---|
| HLFmulBarb1 | Mullus barbatus | Red mullet | | 37007 | Actinopterygii; Actinopte | GCA_049638725.1 | NCBI | fMulBar1.1 | Chromosome | 15.04.25 | European Reference Genom | 12673905 | 23702079 |
| HLFmulSurm1A | Mullus surmuletus | Striped red mullet | | 87757 | Actinopterygii; Actinopte | GCA_965276695.1 | NCBI | fMulSur1.hap1.1 | Chromosome | 03.05.25 | WELLCOME SANGER INST | 2381320 | 26015219 |
| HLFmurHele1 | Muraena helena | Mediterranean moray | | 46662 | Actinopterygii; Actinopte | GCA_978019965.1 | NCBI | fMurHel1.1 | Chromosome | 01.02.26 | Genoscope | 55409183 | 107794592 |
| HLFmyoScor1A | Myoxocephalus scorpius | Shorthorn sculpin | short spined sea sc | 8097 | Actinopterygii; Actinopte | GCA_054668685.1 | NCBI | fMyoSco1.hap1 | Chromosome | 23.01.26 | Vertebrate Genomes Project | 2948135 | 37154042 |
| HLFmyrOcel1 | Myrichthys ocellatus | Goldspotted eel | Muraenophis ocella | 721872 | Actinopterygii; Actinopte | GCA_975146105.1 | NCBI | fMyrOce1.1 | Chromosome | 09.10.25 | Genoscope | 47180267 | 95401461 |
| HLFmyxAsi1 | Myxocyprinus asiaticus | Chinese sucker | Carpiodes asiaticus | 70543 | Actinopterygii; Actinopte | GCF_019703515.2 | NCBI | UBuf_Myxa_2 | Chromosome | 26.10.22 | University at Buffalo | 35119607 | 47849308 |
| HLFmyxAsia1 | Myxocyprinus asiaticus | Chinese sucker | Carpiodes asiaticus | 70543 | Actinopterygii; Actinopte | GCF_019703515.2 | NCBI | UBuf_Myxa_2 | Chromosome | 26.10.22 | University at Buffalo | 35119607 | 47849308 |
| HLFnanAch1 | Nannobrachium achirus | Lantern fish | Lampanyctus achir | 473322 | Actinopterygii; Actinopte | GCA_963921795.1 | WELLCOME SANGER INSTITUTE | | | 28.03.25 | | 1304071 | 66219085 |
| HLFnemWhit1 | Nematolebias whitei | Rio pearlfish | Cynolebias whitei,S | 451745 | Actinopterygii; Actinopte | GCF_014905685.2 | NCBI | NemWhi1 | Chromosome | 24.03.21 | Michigan State University | 19984 | 49984095 |
| HLFnemWhit2A | Nematolebias whitei | Rio pearlfish | Simpsonichthys wh | 451745 | Actinopterygii; Actinopte | GCA_059746955.1 | NCBI | fNemWhi1.hap1 | Chromosome | 03.08.26 | Vertebrate Genomes Project | 8161473 | 57904625 |
| neoBri1 | Neolamprologus brichardi | lyretail cichlid | Lamprologus bricha | 32507 | Actinopterygii; Actinopte | GCF_000239395.1 | NCBI | NeoBri1.0 | Scaffold | 22.12.11 | Broad Institute | 13047 | 4430025 |
| HLFneoMult1 | Neolamprologus multifasciatus | Multi | Lamprologus multif | 420107 | Actinopterygii; Actinopte | GCA_963576455.2 | NCBI | fNeoMul1.2 | Chromosome | 23.07.24 | WELLCOME SANGER INST | 6446225 | 37578393 |
| HLFneoBico1 | Neostethus bicornis | Two-horned Priapiumfish | | 300306 | Actinopterygii; Actinopte | GCA_902685375.1 | NCBI | fNeoBic2.1 | Chromosome | 26.11.19 | SC | 23089617 | 29119677 |
| HLFnerOphi1 | Nerophis ophidion | Straightnose pipefish | Syngnathus ophidic | 159077 | Actinopterygii; Actinopte | GCF_033978795.1 | NCBI | RoL_Noph_v1.0 | Chromosome | 01.12.23 | University of Idaho at Mosco | 4791538 | 66953617 |
| HLFnotArro1 | Notacanthus arrontei | Arrontes spiny eel | | 3138048 | Actinopterygii; Actinopte | GCA_052815665.1 | NCBI | ASM5281566v1 | Scaffold | 24.09.25 | Interdisciplinary Centre of M | 54343 | 848784 |
| HLFnotChem1 | Notacanthus chemnitzii | Snubnosed spiny eel | largescale tapirfish | 143895 | Actinopterygii; Actinopte | GCA_051992605.1 | NCBI | ASM5199260v1 | Scaffold | 13.08.25 | Fish10K | 1759745 | 1878881 |
| HLFnotFurz3 | Nothobranchius furzeri | Turquoise killifish | | 105023 | Actinopterygii; Actinopte | GCF_043380555.1 | NCBI | NfurGRZ-RIMD1 | Chromosome | 21.10.24 | Squalomix Extra | 9298000 | 76394082 |
| HLnotFur2 | Nothobranchius furzeri | turquoise killifish | | 105023 | Actinopterygii; Actinopte | GCF_027789165.1 | NCBI | UI_Nfuz_MZM_1.0 | Scaffold | 12.01.23 | University of Idaho at Mosco | 707518 | 42375988 |
| HLFnotCeli1 | Notolabrus celidotus | New Zealand spotty | spotty,Labrus celido | 1203425 | Actinopterygii; Actinopte | GCF_009762535.1 | NCBI | fNotCel1.pri | Chromosome | 18.12.19 | Vertebrate Genomes Project | 3748462 | 37090664 |
| notCor1 | Notothenia coriiceps | black rockcod | yellowbelly rockcod | 8208 | Actinopterygii; Actinopte | GCF_000735185.1 | NCBI | NC01 | Scaffold | 29.07.14 | Antarctic Fish Genome Proje | 17492 | 217655 |
| HLFochElon1 | Ochetobius elongatus | Channel sharpbelly | Opsarius elongatus | 143615 | Actinopterygii; Actinopte | GCA_047495795.1 | NCBI | ASM4749579v1 | Chromosome | 07.02.25 | Jianghan University | 24420890 | 35246345 |
| HLFodoLace1 | Odontamblyopus lacepedii | Warasubo | Amblyopus lacepec | 714202 | Actinopterygii; Actinopte | GCA_034769755.1 | NCBI | ASM3476975v1 | Chromosome | 29.12.23 | Zhejiang Ocean University | 12122453 | 42702054 |
| HLFodoRebe1 | Odontamblyopus rebecca | Bony fishes | | 714203 | Actinopterygii; Actinopte | GCA_030686955.1 | NCBI | ASM3068695v1 | Chromosome | 08.08.23 | Northwestern Polytechnical | 24516954 | 41673572 |
| HLFodoBona1A | Odontesthes bonariensis | Pejerrey | Atherina bonariens | 219752 | Actinopterygii; Actinopte | GCA_027942865.1 | NCBI | fOdoBon6.hap1 | Chromosome | 24.01.23 | Vertebrate Genomes Project | 9831534 | 39252737 |
| HLFonyLini1 | Onychostoma lini | Lins shoveljaw carp | Varicorhinus lini | 670200 | Actinopterygii; Actinopte | GCA_059333425.2 | NCBI | ASM5933342v2 | Chromosome | 13.07.26 | Hunan Fisheries Research I | 32828781 | 34893730 |
| HLFonyMacr1 | Onychostoma macrolepis | Largescale shoveljaw carp | Varicorhinus macro | 369639 | Actinopterygii; Actinopte | GCF_012432095.1 | NCBI | ASM1243209v1 | Chromosome | 17.04.20 | SOUTHWEST UNIVERSITY | 10809623 | 34067727 |
| HLFophCons1A | Ophthalmolebias constanciae | featherfin pearlfish | Cynolebias constar | 941694 | Actinopterygii; Actinopte | GCA_058774925.1 | NCBI | fOphCon1.hap1 | Chromosome | 02.07.26 | Vertebrate Genomes Project | 6721936 | 76004943 |
| HLFopsBeta1 | Opsanus beta | Gulf toadfish | Batrachus tau beta | 95145 | Actinopterygii; Actinopte | GCA_040802735.1 | NCBI | UM_OBeta_2.1 | Chromosome | 22.07.24 | University of Miami Rosenst | 40030226 | 98402768 |
| HLFopsBide1 | Opsariichthys bidens | Chinese hooksnout carp | Opsariichthys uncir | 141458 | Actinopterygii; Actinopte | GCA_060251745.1 | NCBI | HZAU_OBidYY_1.0 | Complete Genome | 18.08.26 | Huazhong Agricultural Unive | 26185288 | 26185288 |
| HLFopsPach1 | Opsariichthys pachycephalus | Thickhead hooksnout carp | Zacco pachycepha | 239087 | Actinopterygii; Actinopte | GCA_056506455.1 | NCBI | ASM5650645v1 | Chromosome | 01.04.26 | Academia Sinica, Taiwan | 1300285 | 21861989 |
| HLForeAure1 | Oreochromis aureus | Blue tilapia | Oreochromis aurea | 47969 | Actinopterygii; Actinopte | GCF_013358895.1 | NCBI | ZZ_aureus | Chromosome | 19.06.20 | University of Vienna | 4182292 | 40723988 |
| oreNil2 | Oreochromis niloticus | Nile tilapia | Oreochromis nilotic | 8128 | Actinopterygii; Actinopte | GCF_000188235.2 | NCBI | Orenil1.1 | Chromosome | 08.02.12 | Broad Institute | 29493 | 2766223 |
| oreNil3 | Oreochromis niloticus | Nile tilapia | Oreochromis nilotic | 8128 | Actinopterygii; Actinopte | GCF_001858045.1 | NCBI | ASM185804v2 | Chromosome | 21.11.16 | University of Maryland | 3090215 | 37007722 |
| HLForeDaqi1 | Oreonectes daqikongensis | Daqikong cave loach | Troglonectes daqik | 1886673 | Actinopterygii; Actinopte | GCA_052426585.1 | NCBI | IHB_Slab_Bing_1.1 | Chromosome | 03.09.25 | Chinese Academy of Scienc | 19444260 | 23570105 |
| HLForePlat1 | Oreonectes platycephalus | Flatheaded loach | | 341095 | Actinopterygii; Actinopte | GCA_045838225.1 | NCBI | ASM4583822v1 | Chromosome | 09.12.24 | The University of Hong Kong | 7087722 | 21911735 |
| HLForyCurv1 | Oryzias curvinotus | Hainan medaka | Aplocheilus curvinc | 104658 | Actinopterygii; Actinopte | GCA_023969325.1 | NCBI | ASM2396932v1 | Chromosome | 28.06.22 | Guangdong Ocean Universit | 1405576 | 34747934 |
| HLForyJava1 | Oryzias javanicus | Javanese ricefish | Aplocheilus javanic | 123683 | Actinopterygii; Actinopte | GCA_003999625.1 | NCBI | OJAV_1.1 | Chromosome | 08.01.19 | INRA (Fish Physiology and G | 3558013 | 35390520 |
| **HLoryLati4** | **Oryzias latipes** | **Japanese medaka** | **medaka,Japanese** | **8090** | **Actinopterygii; Actino** | **GCF_053564925.1** | **NCBI** | **Olatipes_Hd-rR_3.1** | **Chromosome** | **27.09.25** | **Department of Computatio** | **36065826** | **36065826** |
| HLForySine1 | Oryzias sinensis | Chinese medaka | Oryzias latipes sine | 183150 | Actinopterygii; Actinopte | GCA_037389245.1 | NCBI | ASM3738924v1 | Chromosome | 19.03.24 | Guangdong ocean university | 504681 | 30386322 |
| HLFoxyMarm1 | Oxyeleotris marmorata | Marble goby | Bostrichthys marmo | 86250 | Actinopterygii; Actinopte | GCA_040285405.1 | NCBI | O_marmorata v1.0 | Chromosome | 25.06.24 | Perl River Fisheries Researc | 13717020 | 45089902 |
| HLFpaeCypr1 | Paedocypris micromegethes | Micro paedocypris | | 1093616 | Actinopterygii; Actinopte | GCA_028031935.1 | NCBI | ASM2803193v1 | Chromosome | 31.01.23 | Universiti Sains Malaysia | 63146 | 29801667 |
| HLFpagBorc1 | Pagothenia borchgrevinki | Bald rockcod | Trematomus borchg | 8213 | Actinopterygii; Actinopte | GCA_044885175.1 | NCBI | PborFfbFv9 | Chromosome | 13.11.24 | catchenlab_notothenioids | 1806733 | 42668771 |
| HLFpamArge1 | Pampus argenteus | Silver pomfret | Stromateoides arge | 206143 | Actinopterygii; Actinopte | GCA_036937835.1 | NCBI | ASM3693783v1 | Chromosome | 06.03.24 | Ningbo University | 24748353 | 24748353 |
| HLFparBima1 | Parabotia bimaculata | Doublespotted river loach | | 1173609 | Actinopterygii; Actinopte | GCA_054883495.1 | NCBI | ASM5488349v1 | Chromosome | 30.01.26 | Chongqing University of Arts | 21191516 | 23691630 |
| HLFparPeki1 | Parabramis pekinensis | White Amur bream | Abramis pekinensis | 75358 | Actinopterygii; Actinopte | GCA_057375095.1 | NCBI | BGI_Ppek_1.0 | Complete Genome | 11.05.26 | BGI | 40369503 | 40369503 |
| HLFparGuic1 | Paracanthobrama guichenoti | Spined bream gudgeon | | 291819 | Actinopterygii; Actinopte | GCA_018749465.1 | NCBI | ASM1874946v1 | Chromosome | 08.06.21 | Chinese Academy of Fishery | 1965784 | 38753313 |
| HLFparMana1 | Parachromis managuensis | Guapote tigre | Parachromis mana | 172535 | Actinopterygii; Actinopte | GCA_040437545.1 | NCBI | ASM4043754v1 | Chromosome | 02.07.24 | Perl River Fisheries Researc | 5144572 | 38189600 |
| HLFparOliv1 | Paralichthys olivaceus | Japanese flounder | bastard halibut,Hip | 8255 | Actinopterygii; Actinopte | GCF_024713975.1 | NCBI | ASM2471397v2 | Chromosome | 25.08.22 | Yellow Sea fisheries Resear | 24354382 | 26045262 |
| HLFparRang1 | Parambassis ranga | Indian glassy fish | Ambassis ranga,Ch | 210632 | Actinopterygii; Actinopte | GCA_900634625.2 | NCBI | fParRan2.2 | Chromosome | 31.07.20 | SC | 5080925 | 22993012 |
| HLFparDabr1 | Paramisgurnus dabryanus | Largescale loach | Misgurnus dabryan | 90735 | Actinopterygii; Actinopte | GCF_030506205.2 | NCBI | PD_genome_1.1 | Chromosome | 03.09.24 | ihb | 1000000 | 41695668 |
| HLFparBiac1 | Parupeneus biaculeatus | Ray-finned fishes | Upeneus biaculeatu | 2862834 | Actinopterygii; Actinopte | GCA_042823925.3 | NCBI | ASM4282392v3 | Chromosome | 26.03.25 | Guangdong Ocean Universit | 9351352 | 28908071 |
| HLFpelMari1 | Pelmatolapia mariae | Spotted tilapia | Tilapia mariae | 158779 | Actinopterygii; Actinopte | GCF_036321145.2 | NCBI | Pm_UMD_F_2 | Chromosome | 17.04.24 | University of Maryland | 31656669 | 42111825 |
| HLFpemScho1A | Pempheris schomburgkii | Glassy sweeper | Pempheris schomb | 1182198 | Actinopterygii; Actinopte | GCA_054100275.1 | NCBI | fPemSco2.hap1 | Chromosome | 19.12.25 | Vertebrate Genomes Project | 6822809 | 29112985 |
| HLFperFlav1 | Perca flavescens | Yellow perch | Morone flavescens | 8167 | Actinopterygii; Actinopte | GCF_004354835.1 | NCBI | PFLA_1.0 | Chromosome | 19.03.19 | INRA (Fish Physiology and G | 4268950 | 37412490 |
| HLFperFluv1 | Perca fluviatilis | European perch | redfin,perch | 8168 | Actinopterygii; Actinopte | GCF_010015445.1 | NCBI | GENO_Pfluv_1.0 | Chromosome | 30.01.20 | SEX'PERCH | 4197643 | 39550354 |
| HLFperSchr1 | Perca schrenkii | Balkhash perch | | 210850 | Actinopterygii; Actinopte | GCA_025617405.1 | NCBI | perSch-LR | Chromosome | 11.10.22 | IGB Leibniz-Institute of Fres | 3162456 | 36400992 |
| HLFperGlen1 | Perccottus glenii | Chinese sleeper | Amur sleeper,Percc | 284583 | Actinopterygii; Actinopte | GCA_024416835.2 | NCBI | ASM2441683v2 | Chromosome | 06.04.23 | Institute of Hydrobiology, Ch | 4646325 | 33774371 |
| HLFperRega1 | Percocypris regani | Regans perch carp | Percocypris pingi re | 1080299 | Actinopterygii; Actinopte | GCA_060235315.1 | NCBI | ASM6023531v1 | Chromosome | 18.08.26 | Wuhan Donghu University | 1029545 | 34372401 |
| HLFperMagn1 | Periophthalmus magnuspinnat | Mudskipper | | 409849 | Actinopterygii; Actinopte | GCF_009829125.3 | NCBI | fPerMag1.2.pri | Chromosome | 21.03.23 | Vertebrate Genomes Project | 2301275 | 32865169 |

### Supplementary Table 10: Fish genomes aligned to the medaka T2T assembly.

The reference species is in bold.

| Assembly name | Species | Common name | Other species names | Species Taxonomy ID | Taxonomic Lineage | NCBI accession | Source of assembly | NCBI assembly name | NCBI assembly status | Submission date | Submitter organization | contig N50 (bp) | scaffold N50 (bp) |
|---|---|---|---|---|---|---|---|---|---|---|---|---|---|
| HLFpetSple1 | Petenia splendida | Bay snook | | 96998 | Actinopterygii; Actinopte | GCA_040437555.1 | NCBI | P_splendida v1.0 | Chromosome | 02.07.24 | Perl River Fisheries Researc | 31459000 | 38806050 |
| HLFphoLeuc1 | Pholidichthys leucotaenia | Convict Blenny | | 390368 | Actinopterygii; Actinopte | GCA_020510985.1 | NCBI | fPhoLeu1.pri | Chromosome | 15.10.21 | G10K | 5867598 | 435632707 |
| HLFphoGunn1 | Pholis gunnellus | Rock gunnel | Blennius gunnellus | 56726 | Actinopterygii; Actinopte | GCA_910591455.2 | NCBI | fPhoGun1.2 | Chromosome | 18.11.21 | WELLCOME SANGER INST | 3519450 | 25364761 |
| HLFphoGrum1 | Phoxinus grumi | Turpan minnow | | 3359361 | Actinopterygii; Actinopte | GCA_055048795.1 | NCBI | XJAU_Pgr_v1.0 | Chromosome | 11.02.26 | Xinjiang Agricultural Univers | 17521639 | 34986944 |
| HLFphoPhox1 | Phoxinus phoxinus | Eurasian minnow | Leuciscus phoxinus | 58324 | Actinopterygii; Actinopte | GCF_949152265.1 | NCBI | fPhoPho1.1 | Chromosome | 15.02.23 | WELLCOME SANGER INST | 1988965 | 36753459 |
| HLFphyEque1 | Phycodurus eques | Leafy seadragon | Glauert's sea-drago | 693459 | Actinopterygii; Actinopte | GCF_024500275.1 | NCBI | UOR_Pequ_1.1 | Chromosome | 03.08.22 | University of Oregon | 16851628 | 30018624 |
| HLFphyTaen1 | Phyllopteryx taeniolatus | Common seadragon | Syngnatus taeniola | 161469 | Actinopterygii; Actinopte | GCF_024500385.1 | NCBI | UOR_Ptae_1.2 | Chromosome | 03.08.22 | University of Oregon | 9935855 | 31005324 |
| HLFpimProm1 | Pimephales promelas | Fathead minnow | | 90988 | Actinopterygii; Actinopte | GCF_988280905.1 | NCBI | fPimPro1.hap1.1 | Chromosome | 17.09.26 | WELLCOME SANGER INST | 21261307 | 37324483 |
| HLFplaMicr1 | Plagiognathops microlepis | Smallscale yellowfin | Xenocypris microle | 70548 | Actinopterygii; Actinopte | GCA_040144785.1 | NCBI | ASM4014478v1 | Chromosome | 13.06.24 | Yangtze River Fisheries Res | 38802614 | 39984115 |
| HLFplaFles1 | Platichthys flesus | European flounder | Platicthys flesus,Ple | 8260 | Actinopterygii; Actinopte | GCF_949316205.1 | NCBI | fPlaFle2.1 | Chromosome | 05.04.23 | WELLCOME SANGER INST | 2078972 | 26770804 |
| HLFplaStel1 | Platichthys stellatus | Starry flounder | Pleuronectes stella | 195632 | Actinopterygii; Actinopte | GCA_047651785.1 | NCBI | ASM4765178v1 | Chromosome | 11.02.25 | Yellow Sea Fisheries Resea | 10002397 | 26190500 |
| HLFpleLeop1 | Plectropomus leopardus | Leopard coralgrouper | leopard coral trout, | 160734 | Actinopterygii; Actinopte | GCF_008729295.1 | NCBI | YSFRI_Pleo_2.0 | Chromosome | 27.05.20 | Yellow Sea Fisheries Resea | 897070 | 33285428 |
| HLFplePlat1 | Pleuronectes platessa | European plaice | plaice | 8262 | Actinopterygii; Actinopte | GCF_947347685.1 | NCBI | fPlePla1.1 | Chromosome | 29.11.22 | WELLCOME SANGER INST | 1477112 | 26648505 |
| poeFor1 | Poecilia formosa | Amazon molly | Limia formosa,Moll | 48698 | Actinopterygii; Actinopte | GCF_000485575.1 | NCBI | Poecilia_formosa-5.1.2 | Scaffold | 28.10.13 | Aquatic Genome Models | 57472 | 1574226 |
| HLFpoePict1 | Poecilia picta | Swamp guppy | Micropoecilia picta, | 69234 | Actinopterygii; Actinopte | GCA_033032245.1 | NCBI | UBC_Ppic_1.0 | Chromosome | 27.10.23 | University of British Columbi | 7297303 | 33053486 |
| poeRet1 | Poecilia reticulata | guppy | Poecilia latipinna re | 8081 | Actinopterygii; Actinopte | GCA_000633615.1 | NCBI | Guppy_female_1.0 | Chromosome | 21.04.14 | Max Planck Institute for Dev | 41913 | 5270359 |
| HLFpogAlbi1 | Pogonophryne albipinna | Whitefin plunderfish | | 1090488 | Actinopterygii; Actinopte | GCA_028583405.1 | NCBI | KU_S6 | Chromosome | 10.02.23 | Korea University | 962244 | 41761029 |
| HLFpolSext1 | Polydactylus sextarius | Blackspot threadfin | Polynemus sextariu | 435218 | Actinopterygii; Actinopte | GCA_016801845.1 | NCBI | ASM1680184v1 | Chromosome | 04.02.21 | Center for Ecological and En | 18418211 | 22256062 |
| HLFproMera1 | Procypris mera | Chinese ink carp | Procypris merus | 1211648 | Actinopterygii; Actinopte | GCA_059058265.1 | NCBI | PMER_YNAU_1.0 | Chromosome | 07.07.26 | Yunnan Agricultural Universi | 25292538 | 32999067 |
| HLFproRaba1 | Procypris rabaudi | Rock carp | Cyprinus rabaudi | 367866 | Actinopterygii; Actinopte | GCA_049638765.1 | NCBI | ASM4963876v1 | Chromosome | 15.04.25 | Southwest University | 32358099 | 33126299 |
| HLFproSemi1 | Proterorhinus semilunaris | Tubenose goby | Gobius semilunaris | 322563 | Actinopterygii; Actinopte | GCA_021464625.1 | NCBI | fProSem1.pri.20201207 | Chromosome | 18.01.22 | The Max Planck Institute of | 7924916 | 39007679 |
| HLFproBol1 | Protomyctophum bolini | Bolins lanternfish | Electrona bolini | 443714 | Actinopterygii; Actinopte | GCA_963924005.1 | WELLCOME SANGER INSTITUTE | | | 28.03.25 | | 1267060 | 45973806 |
| HLFproPar1 | Protomyctophum parallelum | parallel lanternfish | Myctophum paralle | 1091426 | Actinopterygii; Actinopte | GCA_964188405.1 | WELLCOME SANGER INSTITUTE | | | 28.03.25 | | 1024588 | 53459825 |
| HLFpseLept1 | Pseudaspius leptocephalus | Redfin | Leuciscus leptocep | 263870 | Actinopterygii; Actinopte | GCA_046865715.1 | NCBI | ASM4686571v1 | Chromosome | 22.01.25 | Institute of Hydrobiology, Ch | 10879549 | 33555130 |
| HLFpseGeor1 | Pseudochaenichthys georgianu | South Georgia icefish | | 52239 | Actinopterygii; Actinopte | GCF_902827115.2 | NCBI | fPseGeo1.2 | Chromosome | 04.11.22 | Wellcome Sanger Institute | 656910 | 42832159 |
| HLFpseSwir1 | Pseudoliparis swirei | Mariana snailfish | | 2059687 | Actinopterygii; Actinopte | GCF_029220125.1 | NCBI | NWPU_hadal_v1 | Chromosome | 16.03.23 | Northwestern Polytechnical | 4219354 | 25738204 |
| HLFpseAmer1 | Pseudopleuronectes american | Winter flounder | Pleuronectes amer | 8265 | Actinopterygii; Actinopte | GCA_038501795.1 | NCBI | ASM3850179v1 | Chromosome | 29.04.24 | University of Arkansas | 1453594 | 23088511 |
| HLpseAmer2A | Pseudopleuronectes american | Winter flounder | 1792),Pleuronectes | 8265 | Actinopterygii; Actinopte | GCA_054850875.1 | NCBI | fPseAme1.hap1 | Chromosome | 30.01.26 | Vertebrate Genomes Project | 2168314 | 25873033 |
| HLFpseElon1 | Pseudorasbora elongata | Slender pseudorasbora | | 328526 | Actinopterygii; Actinopte | GCA_046055825.1 | NCBI | ASM4605582v1 | Chromosome | 17.12.24 | Freshwater Fisheries Resea | 34398244 | 53690834 |
| HLFpseParv1 | Pseudorasbora parva | Stone moroko | Leuciscus parvus | 51549 | Actinopterygii; Actinopte | GCF_024679245.1 | NCBI | ASM2467924v1 | Chromosome | 16.08.22 | The Max Planck Institute of | 4648668 | 47421265 |
| HLFpsiMain1A | Psilogobius mainlandi | Mainlands goby | | 2108433 | Actinopterygii; Actinopte | GCA_059746265.1 | NCBI | fPsiMai1.hap1 | Chromosome | 02.08.26 | Vertebrate Genomes Project | 27481492 | 59334923 |
| HLFptyJord1 | Ptychidio jordani | Ratmouth barbel | | 369663 | Actinopterygii; Actinopte | GCA_041296075.1 | NCBI | ASM4129607v1 | Chromosome | 15.08.24 | Pearl River Fisheries Resea | 20049598 | 42906297 |
| HLFptyChun1 | Ptychobarbus chungtienensis | Heavy lips fish | Diptychus chungtie | 263526 | Actinopterygii; Actinopte | GCA_062012670.1 | NCBI | ASM62012670v1 | Chromosome | 30.09.26 | Yunnan agricultural universit | 1594855 | 126437241 |
| HLFptyKazn1 | Ptychobarbus kaznakovi | Kaznakovs heavylipped barb | Diptychus kaznako | 263525 | Actinopterygii; Actinopte | GCA_027422405.1 | NCBI | SKLP_Pkaz_1.1 | Chromosome | 28.12.22 | Qinghai University | 528209 | 27726705 |
| HLFptyLuci1 | Ptychocheilus lucius | Colorado pikeminnow | | 232998 | Actinopterygii; Actinopte | GCA_041765585.1 | NCBI | USFWS_Pluc_1.0 | Chromosome | 06.09.24 | U.S. Fish and Wildlife Servic | 12963953 | 41794964 |
| punNye1 | Pundamilia nyererei | - | Haplochromis nyere | 303518 | Actinopterygii; Actinopte | GCF_000239375.1 | NCBI | PunNye1.0 | Scaffold | 22.12.11 | Broad Institute | 22622 | 2525540 |
| HLFpunPung1 | Pungitius pungitius | Ninespine stickleback | Gasterosteus pung | 134920 | Actinopterygii; Actinopte | GCF_949316345.1 | NCBI | fPunPun2.1 | Chromosome | 08.04.23 | WELLCOME SANGER INST | 1362288 | 21005440 |
| HLFpunSine1 | Pungitius sinensis | Amur stickleback | Gasterosteus sinen | 497904 | Actinopterygii; Actinopte | GCA_049949165.1 | NCBI | ASM4994916v1 | Chromosome | 28.04.25 | Zhejiang University | 21937384 | 22433866 |
| HLFpunTetr1 | Puntigrus tetrazona | Sumatra barb | Puntius tetrazona,S | 1606681 | Actinopterygii; Actinopte | GCF_018831695.1 | NCBI | ASM1883169v1 | Chromosome | 10.06.21 | China Academy of Fishery S | 1423374 | 25085836 |
| HLFracCana1 | Rachycentron canadum | Cobia | Gasterosteus cana | 141264 | Actinopterygii; Actinopte | GCA_038496675.1 | NCBI | ASM3849667v1 | Chromosome | 29.04.24 | BGI-Shenzhen | 112917 | 24262886 |
| HLFrasLate1 | Rasbora lateristriata | Yellow rasbora | sidestrap rasbora,L | 590941 | Actinopterygii; Actinopte | GCA_054507245.2 | NCBI | UGM_Raslat_male | Chromosome | 13.10.26 | Faculty of Biology Universita | 203131 | 30365592 |
| HLFreiHipp1 | Reinhardtius hippoglossoides | Greenland flounder | Pleuronectes hippo | 111784 | Actinopterygii; Actinopte | GCA_006182925.3 | NCBI | UL_REHI_2.0 | Chromosome | 25.05.21 | McGill University | 3108829 | 25015410 |
| HLFremAlb1 | Remorina albescens | White suckerfish | Echeneis albescen | 641296 | Actinopterygii; Actinopte | GCA_034769265.1 | NCBI | ASM3476926v1 | Chromosome | 29.12.23 | Ocean University of China | 23122051 | 25658447 |
| HLFrhiNasu1 | Rhinogobio nasutus | Nose gudgeon | Megagobio nasutus | 2590489 | Actinopterygii; Actinopte | GCA_048301585.1 | NCBI | ASM4830158v1 | Chromosome | 04.03.25 | Gansu Fisheries Research I | 38227425 | 38227425 |
| HLFrhiVent1 | Rhinogobio ventralis | Longfinned gudgeon | | 171530 | Actinopterygii; Actinopte | GCA_039654625.1 | NCBI | ASM3965462v1 | Chromosome | 17.05.24 | Yangtze River Fisheries Res | 18099218 | 40824786 |
| HLFrhiSimi1 | Rhinogobius similis | Barecheek goby | Gobius similis,Rhin | 1263952 | Actinopterygii; Actinopte | GCA_019453435.1 | NCBI | ASM1945343v1 | Chromosome | 10.08.21 | Shou(SHANGHAI OCEAN U | 1569660 | 41510926 |
| HLFrhoSine1 | Rhodeus sinensis | Chinese bitterling | | 192373 | Actinopterygii; Actinopte | GCA_061208665.1 | NCBI | ASM6120866v1 | Chromosome | 11.09.26 | Yeungnam University | 2151945 | 30062976 |
| HLFrhyAspr1 | Rhyacichthys aspro | Loach goby | Platyptera aspro | 86220 | Actinopterygii; Actinopte | GCA_036850595.2 | NCBI | ASM3685059v2 | Chromosome | 08.11.24 | Academia Sinica, Taiwan | 1671045 | 24273491 |
| HLFrhyLago1 | Rhynchocypris lagowskii | Amur minnow | Phoxinus lagowskii | 219677 | Actinopterygii; Actinopte | GCA_049462935.1 | NCBI | ASM4946293v1 | Chromosome | 10.04.25 | Huazhong Agricultural Unive | 37081975 | 47078771 |
| HLFrivCyli1A | Rivulus cylindraceus | Green rivulus | | 44707 | Actinopterygii; Actinopte | GCA_058775085.1 | NCBI | fRivCyl1.hap1 | Chromosome | 02.07.26 | Vertebrate Genomes Project | 27593127 | 28797812 |
| HLFromAlbi1 | Romanogobio albipinnatus | Whitefinned gudgeon | Gobio albipinnatus | 260767 | Actinopterygii; Actinopte | GCA_023566225.1 | NCBI | ASM2356622v1 | Chromosome | 31.05.22 | The Max Planck Institute of | 12526464 | 55298942 |
| HLFrutRuti1 | Rutilus rutilus | Roach | Cyprinus rutilus,Leu | 48668 | Actinopterygii; Actinopte | GCF_951802725.1 | NCBI | fRutRut2.1 | Chromosome | 30.05.23 | WELLCOME SANGER INST | 3932511 | 43935812 |
| HLFsalPavo1 | Salaria pavo | Peacock blenny | Lipophrys pavo,Ble | 152553 | Actinopterygii; Actinopte | GCA_043647535.1 | NCBI | SPavo_v1.1 | Chromosome | 23.10.24 | Institute of Science and Env | 3694337 | 31867360 |
| HLFsalFasc1 | Salarias fasciatus | Jewelled blenny | Blennius fasciatus | 181472 | Actinopterygii; Actinopte | GCF_902148845.1 | NCBI | fSalaFa1.1 | Chromosome | 03.07.19 | SC | 2597836 | 32729575 |
| HLsanLuc1 | Sander lucioperca | pike-perch | Lucioperca luciope | 283035 | Actinopterygii; Actinopte | GCF_008315115.2 | NCBI | SLUC_FBN_1.2 | Chromosome | 14.08.20 | Leibniz Institute for Farm An | 6663498 | 41060379 |
| HLFsanVitr1 | Sander vitreus | Walleye | Perca vitrea,Stizost | 283036 | Actinopterygii; Actinopte | GCA_031162955.1 | NCBI | sanVit1 | Chromosome | 07.09.23 | IGB Leibniz-Institute of Fres | 6206245 | 33333317 |
| HLFsarGali1 | Sarotherodon galilaeus | Mango tilapia | Sparus galilaeus,Ti | 8144 | Actinopterygii; Actinopte | GCA_046562855.1 | NCBI | ASM4656285v1 | Chromosome | 08.01.25 | Shanghai Ocean University | 31058222 | 41203619 |
| HLFscaEryt1 | Scardinius erythrophthalmus | Rudd | redeye,Cyprinus er | 58319 | Actinopterygii; Actinopte | GCF_964197995.2 | NCBI | fScaEry2.hap1.2 | Chromosome | 04.07.26 | WELLCOME SANGER INST | 2291051 | 44954600 |
| HLFschMala1 | Schizopygopsis malacanthus | Softspine snowtrout | | 361645 | Actinopterygii; Actinopte | GCA_027474115.1 | NCBI | SKLP_Smal_1.2 | Chromosome | 28.12.22 | Qinghai University | 1898558 | 36493036 |

### Supplementary Table 10: Fish genomes aligned to the medaka T2T assembly.

The reference species is in bold.

| Assembly name | Species | Common name | Other species names | Species Taxonomy ID | Taxonomic Lineage | NCBI accession | Source of assembly | NCBI assembly name | NCBI assembly status | Submission date | Submitter organization | contig N50 (bp) | scaffold N50 (bp) |
|---|---|---|---|---|---|---|---|---|---|---|---|---|---|
| HLFschPylz1 | Schizopygopsis pylzovi | Pylzows snowtrout | | 263523 | Actinopterygii; Actinopte | GCA_027422435.1 | NCBI | SKLP_Spyl_1.3 | Chromosome | 28.12.22 | Qinghai University | 2575971 | 36056370 |
| HLFschYoun1 | Schizopygopsis younghusband | Younghusbands snowtrout | | 263521 | Actinopterygii; Actinopte | GCA_056633435.1 | NCBI | ASM5663343v1 | Chromosome | 08.04.26 | Southwest University | 15724261 | 45033994 |
| HLFschCurv1 | Schizothorax curvilabiatus | Curvedlipped schizothoracin | Racoma curvilabiat | 2036785 | Actinopterygii; Actinopte | GCA_056846425.1 | NCBI | ASM5684642v1 | Chromosome | 22.04.26 | Southwest University | 4489937 | 35445477 |
| HLFschLant1 | Schizothorax lantsangensis | Lancang river schizothoracin | Racoma lantsange | 343527 | Actinopterygii; Actinopte | GCA_027422415.1 | NCBI | SKLP_Slan_1.0 | Chromosome | 28.12.22 | Qinghai University | 2343183 | 36061986 |
| HLFschLiss1 | Schizothorax lissolabiata | Smoothlipped schizothoracin | Schizothorax lissola | 327692 | Actinopterygii; Actinopte | GCA_060511705.1 | NCBI | SLIS_v1.0 | Chromosome | 27.08.26 | Hunan Agricultural University | 1665396 | 29773294 |
| HLFschMacr1 | Schizothorax macropogon | Bigbarbel schizothoracin | Schizothorax racom | 263547 | Actinopterygii; Actinopte | GCA_041051915.1 | NCBI | ASM4105191v1 | Chromosome | 05.08.24 | Sun Yat-sen University | 8285006 | 59429369 |
| HLFscoJapo1 | Scomber japonicus | Chub mackerel | Pneumatophorus ja | 13676 | Actinopterygii; Actinopte | GCF_027409825.1 | NCBI | fScoJap1.pri | Chromosome | 28.12.22 | Vertebrate Genomes Project | 4898551 | 34636535 |
| HLFscoScom1 | Scomber scombrus | Atlantic mackerel | Scomber scomber | 13677 | Actinopterygii; Actinopte | GCF_963691925.1 | NCBI | fScoSco1.1 | Chromosome | 07.12.23 | WELLCOME SANGER INST | 1496448 | 31095048 |
| HLFscoGutt1 | Scomberomorus guttatus | Indo-Pacific king mackerel | Scomberomorus gu | 99343 | Actinopterygii; Actinopte | GCA_038419695.1 | NCBI | ASM3841969v1 | Chromosome | 23.04.24 | Shantou University | 8837785 | 32882740 |
| HLFscoMaxi1 | Scophthalmus maximus | Turbot | Rhombus maximus | 52904 | Actinopterygii; Actinopte | GCF_022379125.1 | NCBI | ASM2237912v1 | Chromosome | 24.02.22 | Yellow Sea fisheries Resear | 25762658 | 25762658 |
| HLFscoBarc1 | Scortum barcoo | Barcoo grunter | Therapon barcoo,ja | 214431 | Actinopterygii; Actinopte | GCA_023238725.1 | NCBI | ASM2323872v1 | Chromosome | 12.05.22 | bgi | 4248160 | 28580765 |
| HLFsebFasc1 | Sebastes fasciatus | Acadian redfish | | 394691 | Actinopterygii; Actinopte | GCF_043250625.1 | NCBI | fSebFas1.pri | Chromosome | 17.10.24 | Vertebrate Genomes Project | 7769413 | 36314571 |
| HLFsebMent1A | Sebastes mentella | Deepwater redfish | | 394696 | Actinopterygii; Actinopte | GCA_054850865.1 | NCBI | fSebMen1.hap1 | Chromosome | 30.01.26 | Vertebrate Genomes Project | 7391707 | 36014244 |
| sebNig1 | Sebastes nigrocinctus | tiger rockfish | | 72089 | Actinopterygii; Actinopte | GCA_000475235.1 | NCBI | Snig1.0 | Scaffold | 22.10.13 | USC | 8171 | 12083 |
| sebRub1 | Sebastes rubrivinctus | flag rockfish | | 72099 | Actinopterygii; Actinopte | GCA_000475215.1 | NCBI | SRub1.0 | Scaffold | 22.10.13 | University of Southern Califo | 13541 | 30046 |
| HLFsebSchl1 | Sebastes schlegelii | Schlegels black rockfish | Korean rockfish,Ko | 214486 | Actinopterygii; Actinopte | GCA_014673565.1 | NCBI | ASM1467356v1 | Chromosome | 21.09.20 | Qingdao Agricultural Univers | 5473395 | 7939220 |
| HLFsebUmbr1 | Sebastes umbrosus | Honeycomb rockfish | Sebastichthys umb | 72105 | Actinopterygii; Actinopte | GCF_015220745.1 | NCBI | fSebUmb1.pri | Chromosome | 03.11.20 | Vertebrate Genomes Project | 11445908 | 34912176 |
| HLFserAure1 | Seriola aureovittata | Yellowtail amberjack | Seriola lalandi aure | 2871759 | Actinopterygii; Actinopte | GCF_021018895.1 | NCBI | ASM2101889v1 | Chromosome | 02.12.21 | Yellow Sea Fisheries Resea | 17994190 | 28520646 |
| HLFsinWui1 | Sinibrama wui | Wus Chinese barb | Chanodichthys wui | 2202366 | Actinopterygii; Actinopte | GCA_040182825.1 | NCBI | SW_HiC | Chromosome | 14.06.24 | Nanchang University | 34421206 | 39564191 |
| HLFsinChua1 | Siniperca chuatsi | Mandarin fish | Chinese bass,Chau | 119488 | Actinopterygii; Actinopte | GCF_020085105.1 | NCBI | ASM2008510v1 | Chromosome | 24.09.21 | Chinese Academy of Scienc | 20478450 | 30013189 |
| HLFsinKner1 | Siniperca knerii | Big-eye mandarin fish | Siniperca kneri | 214812 | Actinopterygii; Actinopte | GCA_011952075.1 | NCBI | sinKne6b | Chromosome | 09.04.20 | IGB Leibniz-Institute of Fres | 77506 | 29777865 |
| HLFsinRoul1 | Siniperca roulei | Slender mandarinfish | Coreosiniperca rou | 358392 | Actinopterygii; Actinopte | GCA_047228765.1 | NCBI | ASM4722876v1 | Chromosome | 28.01.25 | Freshwater Fisheries Resea | 30253703 | 30253703 |
| HLFsinSche1 | Siniperca scherzeri | Leopard mandarin fish | Korean perch | 228252 | Actinopterygii; Actinopte | GCA_027580175.1 | NCBI | ASM2758017v1 | Chromosome | 09.01.23 | Sun Yat-sen University | 16036871 | 30486584 |
| HLFsinBico1 | Sinocyclocheilus bicornutus | Twohorned goldenline fish | | 307966 | Actinopterygii; Actinopte | GCA_054730315.1 | NCBI | ASM5473031v1 | Chromosome | 26.01.26 | Yunnan University | 32150597 | 37410970 |
| HLFsinJii1 | Sinocyclocheilus jii | Jis goldenline fish | | 307964 | Actinopterygii; Actinopte | GCA_049830015.1 | NCBI | ASM4983001v1 | Chromosome | 21.04.25 | Yunnan University | 33954625 | 35342838 |
| HLFsinLong1 | Sinocyclocheilus longicornus | Longhorned goldenline fish | | 3342666 | Actinopterygii; Actinopte | GCA_054730325.1 | NCBI | ASM5473032v1 | Chromosome | 26.01.26 | Yunnan University | 31242598 | 36669540 |
| HLFsinMait1 | Sinocyclocheilus maitianheens | Maitian river goldenline fish | | 307951 | Actinopterygii; Actinopte | GCA_045785285.1 | NCBI | ASM4578528v1 | Chromosome | 09.12.24 | BGI-SZ | 29084 | 30245792 |
| HLFsipTubi1 | Siphamia tubifer | Tuber cardinalfish | | 1536898 | Actinopterygii; Actinopte | GCA_020466265.1 | NCBI | ASM2046626v1 | Chromosome | 15.10.21 | California Academy of Scien | 2340513 | 51162488 |
| HLFsolSene1 | Solea senegalensis | Senegalese sole | | 28829 | Actinopterygii; Actinopte | GCF_019176455.1 | NCBI | IFAPA_SoseM_1 | Chromosome | 09.07.21 | IFAPA | 1188264 | 26091242 |
| HLFsolSol1 | Solea solea | Common sole | Pleuronectes solea | 90069 | Actinopterygii; Actinopte | GCF_958295425.1 | NCBI | fSolSol10.1 | Chromosome | 06.07.23 | WELLCOME SANGER INST | 2587297 | 29068826 |
| HLFsphOrbi1 | Sphaeramia orbicularis | Orbiculate cardinalfish | Apogon orbicularis | 375764 | Actinopterygii; Actinopte | GCF_902148855.1 | NCBI | fSphaOr1.1 | Chromosome | 03.07.19 | SC | 2360121 | 57165184 |
| HLFspiSpin1A | Spinachia spinachia | Sea stickleback | Gasterosteus spina | 206126 | Actinopterygii; Actinopte | GCA_048126635.1 | NCBI | SpiSpi1_v1.hap1 | Chromosome | 27.02.25 | University of Copenhagen | 6606641 | 19449660 |
| HLFspiSpin1B | Spinachia spinachia | Sea stickleback | Gasterosteus spina | 206126 | Actinopterygii; Actinopte | GCA_048127205.1 | NCBI | SpiSpi1_v1.hap2 | Chromosome | 27.02.25 | University of Copenhagen | 6418828 | 19296231 |
| HLFspiCald1 | Spinibarbus caldwelli | Caldwells spiny barb | Barbodes caldwelli | 221414 | Actinopterygii; Actinopte | GCA_039654775.1 | NCBI | ASM3965477v1 | Chromosome | 17.05.24 | Xiamen University | 11828029 | 33912866 |
| HLFspiHoll1 | Spinibarbus hollandi | Hollands carp | | 172906 | Actinopterygii; Actinopte | GCA_057929085.1 | NCBI | SYSU_Shol_1.0 | Chromosome | 04.06.26 | Sun Yat-san Univerity | 28729800 | 35349664 |
| HLFsquArge1 | Squalidus argentatus | Silver gudgeon | Gnathopogon arge | 328520 | Actinopterygii; Actinopte | GCA_062075056.1 | NCBI | ASM62075056v1 | Chromosome | 03.11.26 | Zhejiang Normal University | 41707931 | 41707931 |
| HLFsquCurr1 | Squaliobarbus curriculus | Barbel chub | Leuciscus curriculu | 75372 | Actinopterygii; Actinopte | GCA_046118805.1 | NCBI | ASM4611880v1 | Chromosome | 17.12.24 | South China Normal Univers | 34697585 | 35616712 |
| HLFsquCeph1 | Squalius cephalus | Chub | Leuciscus cephalus | 8284 | Actinopterygii; Actinopte | GCF_949319135.1 | NCBI | fSquCep2.1 | Chromosome | 10.03.23 | WELLCOME SANGER INST | 3040692 | 41795634 |
| HLFsquLaie1 | Squalius laietanus | Catalan chub | | 882990 | Actinopterygii; Actinopte | GCA_989794855.1 | NCBI | fSquLai1.1 | Chromosome | 19.10.26 | Departament de Biologia - U | 41258243 | 41877381 |
| stePar1 | Stegastes partitus | bicolor damselfish | | 144197 | Actinopterygii; Actinopte | GCF_000690725.1 | NCBI | Stegastes_partitus-1.0.2 | Scaffold | 13.05.14 | Aquatic Genome Models | 43010 | 411659 |
| HLFsymMelo1 | Symphodus melops | Corkwing wrasse | Labrus melops | 171736 | Actinopterygii; Actinopte | GCA_947650265.1 | NCBI | fSymMel2.1 | Chromosome | 21.12.22 | WELLCOME SANGER INST | 1186940 | 27641414 |
| HLFsynVerr1 | Synanceia verrucosa | Stonefish | reef stonefish | 51996 | Actinopterygii; Actinopte | GCA_029721515.1 | NCBI | BGI_Synver_1.0 | Chromosome | 18.04.23 | BGI-SZ | 12009665 | 27113652 |
| HLFsynKau1 | Synaphobranchus kaupii | Kaups arrowtooth eel | | 118154 | Actinopterygii; Actinopte | GCA_029718625.1 | NCBI | SKAU_1.1 | Chromosome | 14.04.23 | GenoFish | 519789 | 76846976 |
| HLFsynPict1 | Synchiropus picturatus | Picturesque dragonet | Pterosynchiropus p | 586865 | Actinopterygii; Actinopte | GCA_044231675.1 | NCBI | ASM4423167v1 | Chromosome | 04.11.24 | University of Copenhagen | 17238139 | 23137118 |
| HLFsynSple1 | Synchiropus splendidus | Mandarinfish | Pterosynchiropus s | 270530 | Actinopterygii; Actinopte | GCF_027744825.2 | NCBI | RoL_Sspl_1.0 | Chromosome | 13.01.23 | University of Idaho at Mosco | 26259131 | 26259131 |
| HLFsynBiac1 | Syngnathoides biaculeatus | Alligator pipefish | Syngnathus biacule | 300417 | Actinopterygii; Actinopte | GCF_019802595.1 | NCBI | ASM1980259v1 | Chromosome | 09.09.21 | South China Sea Institute of | 18018000 | 31867959 |
| HLFsynAcus1 | Syngnathus acus | Greater pipefish | Syngnathus rubesc | 161584 | Actinopterygii; Actinopte | GCF_901709675.1 | NCBI | fSynAcu1.2 | Chromosome | 31.07.20 | SC | 11959915 | 14974571 |
| HLFsynScov1 | Syngnathus scovelli | Gulf pipefish | Siphostoma scovel | 161590 | Actinopterygii; Actinopte | GCF_024217435.2 | NCBI | RoL_Ssco_1.2 | Chromosome | 17.10.22 | University of Idaho at Mosco | 15551623 | 17337441 |
| HLFsynTyph1 | Syngnathus typhle | Broad-nosed pipefish | | 161592 | Actinopterygii; Actinopte | GCF_033458585.1 | NCBI | RoL_Styp_1.0 | Chromosome | 13.11.23 | University of Idaho at Mosco | 9083732 | 14905450 |
| takFla1 | Takifugu flavidus | sansaifugu | towny puffer | 433684 | Actinopterygii; Actinopte | GCA_000400755.1 | NCBI | version 1 of Takifugu flavidus | Scaffold | 30.05.13 | IOCAS | 8233 | 315240 |
| fr3 | Takifugu rubripes | torafugu | tiger puffer,Sphaero | 31033 | Actinopterygii; Actinopte | GCF_000180615.1 | NCBI | FUGU5 | Chromosome | 13.10.11 | The Fugu Genome Sequenc | 52883 | 928938 |
| HLFtauBuba1 | Taurulus bubalis | Longspined bullhead | Cottus bubalis | 61643 | Actinopterygii; Actinopte | GCA_910589615.1 | NCBI | fTauBub2.1 | Chromosome | 07.07.21 | WELLCOME SANGER INST | 13037006 | 29138660 |
| HLFtauAdsp1 | Tautogolabrus adspersus | Cunner | Labrus adspersus | 34787 | Actinopterygii; Actinopte | GCA_020745685.1 | NCBI | fTauAds1.pri.cur | Chromosome | 05.11.21 | Vertebrate Genomes Project | 7919333 | 31691308 |
| HLFtelBont1 | Telmatherina bonti | Bonti rainbowfish | | 446457 | Actinopterygii; Actinopte | GCA_933228915.1 | NCBI | fTelBon1.1 | Chromosome | 23.03.22 | WELLCOME SANGER INST | 1254875 | 41523244 |
| tetNig2 | Tetraodon nigroviridis | spotted green pufferfish | | 99883 | Actinopterygii; Actinopte | GCA_000180735.1 | NCBI | ASM18073v1 | Scaffold | 14.05.04 | Genoscope | 29054 | 734039 |
| HLFthaBifa1A | Thalassoma bifasciatum | Bluehead | bluehead wrasse,L | 76338 | Actinopterygii; Actinopte | GCA_054084025.1 | NCBI | fThaBif1.hap1 | Chromosome | 17.12.25 | Vertebrate Genomes Project | 23038093 | 34718116 |
| HLFthaAmaz1 | Thalassophryne amazonica | Amazon toadfish | | 390379 | Actinopterygii; Actinopte | GCF_902500255.1 | NCBI | fThaAma1.1 | Chromosome | 30.09.19 | SC | 2329598 | 118421481 |
| HLFthuAlba1 | Thunnus albacares | Yellowfin tuna | Neothunnus macro | 8236 | Actinopterygii; Actinopte | GCA_914725855.2 | NCBI | fThuAlb1.2 | Chromosome | 06.10.23 | WELLCOME SANGER INST | 26795544 | 34622995 |
| HLFthuMacc1 | Thunnus maccoyii | Southern bluefin tuna | Thynnus maccoyii | 8240 | Actinopterygii; Actinopte | GCF_910596095.1 | NCBI | fThuMac1.1 | Chromosome | 07.07.21 | Wellcome Sanger Institute | 26803536 | 33761101 |

### Supplementary Table 10: Fish genomes aligned to the medaka T2T assembly.

The reference species is in bold.

| Assembly name | Species | Common name | Other species names | Species Taxonomy ID | Taxonomic Lineage | NCBI accession | Source of assembly | NCBI assembly name | NCBI assembly status | Submission date | Submitter organization | contig N50 (bp) | scaffold N50 (bp) |
|---|---|---|---|---|---|---|---|---|---|---|---|---|---|
| HLFthuThyn1 | Thunnus thynnus | Atlantic bluefin tuna | bluefin tuna,Scomb | 8237 | Actinopterygii; Actinopte | GCF_963924715.1 | NCBI | fThuThy2.1 | Chromosome | 29.01.24 | WELLCOME SANGER INST | 2956553 | 34318521 |
| HLFtiaCobi1 | Tiaroga cobitis | Loach minnow | Rhinichthys cobitis | 86932 | Actinopterygii; Actinopte | GCA_030578255.1 | NCBI | ASM3057825v1 | Chromosome | 08.08.23 | UC Berkeley | 8259576 | 48679909 |
| HLFtinTinc1 | Tinca tinca | Tench | Cyprinus tinca | 27717 | Actinopterygii; Actinopte | GCA_061535325.1 | NCBI | ASM61535325v1 | Complete Genome | 21.09.26 | Onemore Technology Co., L | 39759180 | 39759180 |
| HLFtorSine1 | Tor sinensis | Red mahseer | Tor tor sinensis | 369631 | Actinopterygii; Actinopte | GCA_056882195.1 | NCBI | ASM5688219v1 | Chromosome | 24.04.26 | Ministry of Water Resources | 32803902 | 33864830 |
| HLFtorTamb1 | Tor tambra | Thai mahseer | Barbus tambra | 370370 | Actinopterygii; Actinopte | GCA_059995635.1 | NCBI | ASM5999563v1 | Chromosome | 11.08.26 | Pearl River Fisheries Resea | 32428570 | 32428570 |
| HLFtoxHoud1 | Toxabramis houdemeri | Silver blade minnow | | 381608 | Actinopterygii; Actinopte | GCA_062071868.1 | NCBI | T_houdemeri | Chromosome | 01.11.26 | Henan Normal University | 37913139 | 41667610 |
| HLFtoxChat1 | Toxotes chatareus | Largescale archerfish | Coius chatareus | 270537 | Actinopterygii; Actinopte | GCA_016801885.1 | NCBI | ASM1680188v1 | Chromosome | 04.02.21 | Center for Ecological and Er | 8430381 | 23928265 |
| HLFtoxJacu1 | Toxotes jaculatrix | Banded archerfish | northern rifle-fish,S | 941984 | Actinopterygii; Actinopte | GCF_017976425.1 | NCBI | fToxJac2.pri | Chromosome | 15.04.21 | Vertebrate Genomes Project | 15555772 | 26859436 |
| HLFtraOvat1 | Trachinotus ovatus | Derbio | Gasterosteus ovatu | 173339 | Actinopterygii; Actinopte | GCA_022709315.2 | NCBI | Tov_assembly_3.0 | Chromosome | 13.08.24 | Chinese Academy of Fishery | 26488240 | 28467530 |
| HLFtraJapo1 | Trachurus japonicus | Japanese jack mackerel | Caranx trachurus ja | 83875 | Actinopterygii; Actinopte | GCA_045865225.1 | NCBI | Traja_1.0 | Chromosome | 27.08.24 | Japan Fisheries Research a | 1015092 | 36386262 |
| HLFtraTrac1 | Trachurus trachurus | Atlantic horse mackerel | Scomber trachurus | 36212 | Actinopterygii; Actinopte | GCA_905171665.2 | NCBI | fTraTra1.2 | Chromosome | 26.11.21 | Wellcome Sanger Institute | 6490592 | 35447499 |
| HLFtriJapo1 | Trichiurus japonicus | Largehead hairtail | | 235211 | Actinopterygii; Actinopte | GCA_046254865.1 | NCBI | ASM4625486v1 | Chromosome | 23.12.24 | Shanghai Ocean University | 6074046 | 39190577 |
| HLFtriLast1A | Trigloporus lastoviza | Streaked gurnard | Trigla lastoviza,Che | 426095 | Actinopterygii; Actinopte | GCA_987194825.1 | NCBI | fTriLas1.hap1.1 | Chromosome | 08.09.26 | WELLCOME SANGER INST | 16262538 | 28968985 |
| HLFtriBomb1 | Triplophysa bombifrons | Bulgingbrow plateau loach | Nemacheilus bomb | 1652672 | Actinopterygii; Actinopte | GCA_029783895.1 | NCBI | ASM2978389v1 | Chromosome | 18.04.23 | Tarim University | 12651899 | 24251541 |
| HLFtriDala1 | Triplophysa dalaica | Dalai plateau loach | Diplophysa dalaica | 1582913 | Actinopterygii; Actinopte | GCF_015846415.1 | NCBI | ASM1584641v1 | Chromosome | 11.12.20 | HeNan Normal University ar | 9273388 | 23627495 |
| HLFtriEryt1 | Triplophysa erythraea | Bloodred plateau loach | | 3128099 | Actinopterygii; Actinopte | GCA_052818925.1 | NCBI | ASM5281892v1 | Chromosome | 24.09.25 | Hunan Fisheries Research I | 28966947 | 30416603 |
| HLFtriLixi1 | Triplophysa lixianensis | Lixian plateau loach | | 1783475 | Actinopterygii; Actinopte | GCA_041430785.1 | NCBI | ASM4143078v1 | Chromosome | 23.08.24 | marine | 12419652 | 25358741 |
| HLFtriPapp1 | Triplophysa pappenheimi | Pappenheims plateau loach | Nemacheilus pappe | 1792974 | Actinopterygii; Actinopte | GCA_051294615.1 | NCBI | QHUN_TrPap_1.0 | Chromosome | 10.07.25 | Qinghai University | 21485114 | 24406105 |
| HLFtriPseu1 | Triplophysa pseudoscleroptera | Hardfinlike plateau loach | Nemachilus pseudo | 1844429 | Actinopterygii; Actinopte | GCA_059334165.1 | NCBI | ASM5933416v1 | Chromosome | 13.07.26 | Northwest Institute of Platea | 21689600 | 25731662 |
| HLFtriRosa1 | Triplophysa rosa | Rose plateau loach | | 992332 | Actinopterygii; Actinopte | GCF_024868665.1 | NCBI | Trosa_1v2 | Chromosome | 14.09.22 | the National Natural Science | 377582 | 24840772 |
| HLFtriScle1 | Triplophysa scleroptera | Hardfin plateau loach | Nemachilus sclerop | 1636871 | Actinopterygii; Actinopte | GCA_049739055.1 | NCBI | T_scleroptera v1.0 | Chromosome | 17.04.25 | Chinese academy of science | 9089192 | 24378073 |
| HLFtriStew1 | Triplophysa stewarti | Stewarts plateau loach | Diplophysa stewart | 341124 | Actinopterygii; Actinopte | GCA_057193605.1 | NCBI | ASM5719360v1 | Chromosome | 04.05.26 | Anhui University | 20622998 | 25358174 |
| HLFtriStol1 | Triplophysa stolickai | Stoliczkas plateau loach | Nemacheilus stolicz | 3361878 | Actinopterygii; Actinopte | GCA_057944685.1 | NCBI | ASM5794468v1 | Complete Genome | 04.06.26 | National Natural Science Fo | 25807062 | 25807062 |
| HLFtriTibe1 | Triplophysa tibetana | Tibetan plateau loach | Nemacheilus tibeta | 1572043 | Actinopterygii; Actinopte | GCA_008369825.1 | NCBI | ASM836982v1 | Chromosome | 12.09.19 | Gooalgene | 2833080 | 24885746 |
| HLFtriYaop1 | Triplophysa yaopeizhii | Yaos plateau loach | | 1783487 | Actinopterygii; Actinopte | GCA_048296945.1 | NCBI | HZAU_TYAO_T2T_v1 | Complete Genome | 04.03.25 | Huazhong agricultural unive | 26043712 | 26043712 |
| HLFtriYark1 | Triplophysa yarkandensis | Kashgarian loach | Nemacheilus yarka | 1677794 | Actinopterygii; Actinopte | GCA_033220385.1 | NCBI | ASM3322038v1 | Chromosome | 03.11.23 | Huazhong Agricultural Unive | 1255017 | 19081033 |
| HLFvalHisp1 | Valencia hispanica | Valencia toothcarp | Hydrargyra hispani | 195855 | Actinopterygii; Actinopte | GCA_963556495.2 | NCBI | fValHis1.1_MT | Chromosome | 06.12.23 | Centro Nacional de An√°lisis | 38296799 | 56937854 |
| HLFverVari1 | Verasper variegatus | Spotted halibut | Platessa variegata | 82366 | Actinopterygii; Actinopte | GCA_026259375.1 | NCBI | ASM2625937v1 | Chromosome | 23.11.22 | Yellow Sea fisheries Resear | 22761669 | 24817500 |
| HLFvimVimb1 | Vimba vimba | Vimba bream | Cyprinus vimba | 155067 | Actinopterygii; Actinopte | GCA_022828995.1 | NCBI | ASM2282899v1 | Chromosome | 08.04.22 | The Max Planck Institute of | 7031647 | 40102238 |
| HLFxenCanc1 | Xenentodon cancila | Freshwater garfish | Esox cancila,Asian | 129108 | Actinopterygii; Actinopte | GCA_014839995.1 | NCBI | fXenCan1.pri | Chromosome | 02.10.20 | Vertebrate Genomes Project | 2195850 | 28679447 |
| HLFxenArge1 | Xenocypris argentea | Freshwater yellow tail | Leuciscus argenteu | 70546 | Actinopterygii; Actinopte | GCA_046562865.1 | NCBI | ASM4656286v1 | Chromosome | 08.01.25 | Yangtze River Fisheries Res | 35871634 | 38125623 |
| HLFxenDavi1 | Xenocypris davidi | Davids yellowfin | | 291826 | Actinopterygii; Actinopte | GCA_048182625.1 | NCBI | ASM4818262v1 | Chromosome | 28.02.25 | Xinyang Agriculture and Fore | 31018029 | 40131624 |
| HLFxipGlad1 | Xiphias gladius | Swordfish | | 8245 | Actinopterygii; Actinopte | GCF_016859285.1 | NCBI | ASM1685928v1 | Chromosome | 12.02.21 | Institute of Deep-Sea Scienc | 5252707 | 29220096 |
| HLFxipBirc1 | Xiphophorus birchmanni | Sheepshead swordtail | | 32469 | Actinopterygii; Actinopte | GCA_036418095.1 | NCBI | xbir-COAC-16-VIII-22-M_v20 | Chromosome | 07.02.24 | Stanford University | 26085954 | 32557555 |
| HLFxipCort1 | Xiphophorus cortezi | Delicate swordtail | Xiphophorus monte | 32472 | Actinopterygii; Actinopte | GCA_041380905.1 | NCBI | ASM4138090v1 | Chromosome | 21.08.24 | University of California, Los | 28355538 | 32220398 |
| HLFxipCouc1 | Xiphophorus couchianus | Monterrey platyfish | Limia couchiana | 32473 | Actinopterygii; Actinopte | GCF_001444195.1 | NCBI | X_couchianus-1.0 | Chromosome | 19.09.18 | McDonnell Genome Institute | 15315838 | 30550352 |
| HLFxipHell1 | Xiphophorus hellerii | Green swordtail | Xiphophorus heller | 8084 | Actinopterygii; Actinopte | GCF_003331165.1 | NCBI | Xiphophorus_hellerii-4.1 | Chromosome | 05.12.19 | McDonnell Genome Institute | 7084538 | 32404057 |
| HLFxipMacu2 | Xiphophorus maculatus | Southern platyfish | Platypoecilus macu | 8083 | Actinopterygii; Actinopte | GCF_002775205.1 | NCBI | X_maculatus-5.0-male | Chromosome | 07.12.17 | The Genome Institute, Wash | 9181372 | 31535491 |
| xipMac1 | Xiphophorus maculatus | southern platyfish | Platypoecilus macu | 8083 | Actinopterygii; Actinopte | GCF_000241075.1 | NCBI | Xiphophorus_maculatus-4.4 | Scaffold | 06.01.12 | The Genome Institute, Wash | 22273 | 1303070 |
| HLFxipMali1 | Xiphophorus malinche | Highland swordtail | | 32476 | Actinopterygii; Actinopte | GCA_041429825.1 | NCBI | ASM4142982v1 | Chromosome | 23.08.24 | Stanford University | 20992352 | 32265334 |
| HLFxyrTexa1 | Xyrauchen texanus | Razorback sucker | Catostomus texanu | 154827 | Actinopterygii; Actinopte | GCF_025860055.1 | NCBI | RBS_HiC_50CHRs | Chromosome | 26.10.22 | University at Buffalo | 5095822 | 43767000 |
| HLFxyrNova1 | Xyrichtys novacula | Pearly razorfish | Coryphaena novac | 13765 | Actinopterygii; Actinopte | GCA_962446985.1 | NCBI | fXyrNov1.1 | Chromosome | 19.08.23 | IMEDEA | 21535717 | 34328652 |
| HLFyaoPach1 | Yaoshania pachychilus | Panda loach | Protomyzon pachyc | 1772095 | Actinopterygii; Actinopte | GCA_054948905.1 | NCBI | SWU_YPac_1.0 | Chromosome | 06.02.26 | Southwest University | 8584184 | 19000596 |
| HLFzacPlat1 | Zacco platypus | Freshwater minnow | Opsariichthys platy | 80810 | Actinopterygii; Actinopte | GCA_038088235.1 | NCBI | ASM3808823v1 | Chromosome | 17.04.24 | Incheon National University | 31873553 | 33346874 |
| HLFzinZin1 | Zingel zingel | Zingel | Aspro zingel,Perca | 210855 | Actinopterygii; Actinopte | GCA_023566125.1 | NCBI | ASM2356612v1 | Chromosome | 31.05.22 | The Max Planck Institute of | 10133874 | 37573842 |
| HLFzoaViv1 | Zoarces viviparus | Viviparous blenny | Blennius viviparus, | 48416 | Actinopterygii; Actinopte | GCA_040110945.1 | NCBI | Zoavi_1_2 | Chromosome | 12.06.24 | University of Trier | 10929469 | 26101846 |

### Supplementary Table 10: Fish genomes aligned to the medaka T2T assembly.

The reference species is in bold.

| Assembly name | Species | Common name | Other species names | Species Taxonomy ID | Taxonomic Lineage | NCBI accession | Source of assembly | NCBI assembly name | NCBI assembly status | Submission date | Submitter organization | contig N50 (bp) | scaffold N50 (bp) |
|---|---|---|---|---|---|---|---|---|---|---|---|---|---|

### Supplementary Table 10: Fish genomes aligned to the medaka T2T assembly.

The reference species is in bold.

| Assembly name | Species | Common name | Other species names | Species Taxonomy ID | Taxonomic Lineage | NCBI accession | Source of assembly | NCBI assembly name | NCBI assembly status | Submission date | Submitter organization | contig N50 (bp) | scaffold N50 (bp) |
|---|---|---|---|---|---|---|---|---|---|---|---|---|---|

### Supplementary Table 10: Fish genomes aligned to the medaka T2T assembly.

The reference species is in bold.

| Assembly name | Species | Common name | Other species names | Species Taxonomy ID | Taxonomic Lineage | NCBI accession | Source of assembly | NCBI assembly name | NCBI assembly status | Submission date | Submitter organization | contig N50 (bp) | scaffold N50 (bp) |
|---|---|---|---|---|---|---|---|---|---|---|---|---|---|

### Supplementary Table 10: Fish genomes aligned to the medaka T2T assembly.

The reference species is in bold.

| Assembly name | Species | Common name | Other species names | Species Taxonomy ID | Taxonomic Lineage | NCBI accession | Source of assembly | NCBI assembly name | NCBI assembly status | Submission date | Submitter organization | contig N50 (bp) | scaffold N50 (bp) |
| --- | --- | --- | --- | --- | --- | --- | --- | --- | --- | --- | --- | --- | --- |

### Supplementary Table 10: Fish genomes aligned to the medaka T2T assembly.

The reference species is in bold.

| Assembly name | Species | Common name | Other species names | Species Taxonomy ID | Taxonomic Lineage | NCBI accession | Source of assembly | NCBI assembly name | NCBI assembly status | Submission date | Submitter organization | contig N50 (bp) | scaffold N50 (bp) |
| --- | --- | --- | --- | --- | --- | --- | --- | --- | --- | --- | --- | --- | --- |

### Supplementary Table 10: Fish genomes aligned to the medaka T2T assembly.

The reference species is in bold.

| Assembly name | Species | Common name | Other species names | Species Taxonomy ID | Taxonomic Lineage | NCBI accession | Source of assembly | NCBI assembly name | NCBI assembly status | Submission date | Submitter organization | contig N50 (bp) | scaffold N50 (bp) |
|---|---|---|---|---|---|---|---|---|---|---|---|---|---|

### Supplementary Table 10: Fish genomes aligned to the medaka T2T assembly.

The reference species is in bold.

| Assembly name | Species | Common name | Other species names | Species Taxonomy ID | Taxonomic Lineage | NCBI accession | Source of assembly | NCBI assembly name | NCBI assembly status | Submission date | Submitter organization | contig N50 (bp) | scaffold N50 (bp) |
|---|---|---|---|---|---|---|---|---|---|---|---|---|---|

### Supplementary Table 10: Fish genomes aligned to the medaka T2T assembly.

The reference species is in bold.

| Assembly name | Species | Common name | Other species names | Species Taxonomy ID | Taxonomic Lineage | NCBI accession | Source of assembly | NCBI assembly name | NCBI assembly status | Submission date | Submitter organization | contig N50 (bp) | scaffold N50 (bp) |
|---|---|---|---|---|---|---|---|---|---|---|---|---|---|

### Supplementary Table 10: Fish genomes aligned to the medaka T2T assembly.

The reference species is in bold.

| Assembly name | Species | Common name | Other species names | Species Taxonomy ID | Taxonomic Lineage | NCBI accession | Source of assembly | NCBI assembly name | NCBI assembly status | Submission date | Submitter organization | contig N50 (bp) | scaffold N50 (bp) |
|---|---|---|---|---|---|---|---|---|---|---|---|---|---|

### Supplementary Table 10: Fish genomes aligned to the medaka T2T assembly.

The reference species is in bold.

| Assembly name | Species | Common name | Other species names | Species Taxonomy ID | Taxonomic Lineage | NCBI accession | Source of assembly | NCBI assembly name | NCBI assembly status | Submission date | Submitter organization | contig N50 (bp) | scaffold N50 (bp) |
|---|---|---|---|---|---|---|---|---|---|---|---|---|---|

### Supplementary Table 10: Fish genomes aligned to the medaka T2T assembly.

The reference species is in bold.

| Assembly name | Species | Common name | Other species names | Species Taxonomy ID | Taxonomic Lineage | NCBI accession | Source of assembly | NCBI assembly name | NCBI assembly status | Submission date | Submitter organization | contig N50 (bp) | scaffold N50 (bp) |
| --- | --- | --- | --- | --- | --- | --- | --- | --- | --- | --- | --- | --- | --- |

### Supplementary Table 10: Fish genomes aligned to the medaka T2T assembly.

The reference species is in bold.

| Assembly name | Species | Common name | Other species names | Species Taxonomy ID | Taxonomic Lineage | NCBI accession | Source of assembly | NCBI assembly name | NCBI assembly status | Submission date | Submitter organization | contig N50 (bp) | scaffold N50 (bp) |
|---|---|---|---|---|---|---|---|---|---|---|---|---|---|

### Supplementary Table 10: Fish genomes aligned to the medaka T2T assembly.

The reference species is in bold.

| Assembly name | Species | Common name | Other species names | Species Taxonomy ID | Taxonomic Lineage | NCBI accession | Source of assembly | NCBI assembly name | NCBI assembly status | Submission date | Submitter organization | contig N50 (bp) | scaffold N50 (bp) |
|---|---|---|---|---|---|---|---|---|---|---|---|---|---|
